# Scalable Photobiocatalytic Asymmetric Synthesis of Heterocyclic Non-Canonical Amino Acids

**DOI:** 10.64898/2026.11.30.764648

**Authors:** Tim Ke, Long P. Dinh, Binh Khanh Mai, Alexander A. Mikhailovsky, Qiang Yang, Xiaoyong Li, Yufei Wei, David L. Logsdon, Qilei Zhu, Jiang Wang, Peng Liu, Yang Yang

**Author notes:** Corresponding Author **Jiang Wang** – Synthetic Molecule Design and Development, Lilly Research Laboratories, Eli Lilly and Company, Indianapolis, Indiana 46285, United States;, **Peng Liu** – Department of Chemistry, University of Pittsburgh, Pittsburgh, Pennsylvania 15260, United States;, **Yang Yang** − Department of Chemistry and Biochemistry, University of California Santa Barbara, Santa Barbara, California 93106, United States; Department of Bioengineering, Biomolecular Science and Engineering (BMSE) Program, and Howard Hughes Medical Institute, University of California Santa Barbara, Santa Barbara, California 93106, United States.

## Abstract

Heteroaryl non-canonical amino acids are valuable building blocks in peptide therapeutics, yet efficient catalytic methods for the asymmetric synthesis of α,α-disubstituted heteroaryl amino acids remain largely underdeveloped. Here we report the directed evolution of a pyridoxal 5′-phosphate (PLP)-dependent threonine aldolase for the photobiocatalytic synthesis of heteroaryl amino acids bearing a fully substituted α-stereogenic center. Guided by substrate-tunnel engineering, iterative site-saturation mutagenesis and screening furnished an evolved enzyme that catalyzed intermolecular radical C–C bond formation with substantially enhanced activity while maintaining excellent stereocontrol. The resulting biocatalyst accommodated a broad range of medicinally relevant heterocycles, including pyridines, pyrimidines, pyrazines, quinolines, bipyridines, thiazoles, oxazoles, isoxazoles, and pyrazoles, providing the corresponding α-tetrasubstituted amino acids in excellent yields with total turnover numbers of up to 1,500 and enantiomeric ratios of >99:1. Spectroscopic studies revealed that directed evolution promoted the formation and stabilization of the key PLP quinonoid intermediate, while time-resolved luminescence measurements showed that the quinonoid excited-state lifetime remained unaffected and therefore did not account for the enhanced catalytic efficiency. Molecular dynamics simulations identified substrate-access tunnel broadening as the principal origin of the improved catalytic activity. Furthermore, the evolved enzyme could be deployed as whole cells, clarified lysates, or lyophilized cell-free lysates and, together with an in-line filtration photoreactor, enabled a multigram-scale photobiocatalytic synthesis of heteroaryl amino acids. These results established substrate-tunnel engineering as a useful strategy for enhancing pyridoxal radical biocatalysis and advanced photobiocatalysis toward practical applications in asymmetric amino acid synthesis.

**Table of Content:** 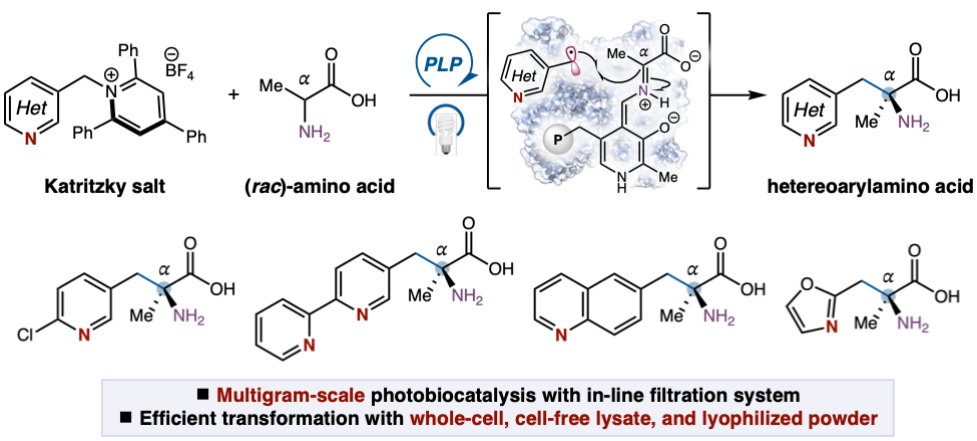

## INTRODUCTION

Non-canonical amino acids have emerged as critical building blocks in peptide therapeutics due to their unique physicochemical characteristics distinct from canonical amino acids.^1^ Among this class, heteroaryl amino acids are particularly valuable in peptide drug discovery and development, as they serve as bioisosteric replacements for canonical aromatic side chains while modulating hydrogen bonding capacity, lipophilicity, and metabolic stability. Heteroaryl ncAAs have been incorporated into multiple marketed peptide drugs,^2^ most prominently the gonadotropin-releasing hormone (GnRH) antagonist family, including Degarelix, Ganirelix, Cetrorelix and Abarelix (Scheme 1(A)).^3^ Among these heterocyclic amino acids, the asymmetric synthesis of α,α-disubstituted-α-amino acids possessing a sterically hindered, fully substituted α-stereogenic center represents a particularly challenging problem for both chemical and biological synthesis. Currently implemented process-scale production of these amino acids relies on stoichiometric quantities of chiral auxiliaries in multistep sequences involving protection and deprotection and generates a significant amount of waste (Scheme 1(B)).^4,5^ In particular, when heterocyclic benzylic halides are applied, the competitive reaction of the electrophilic *N*-heterocycle with the enolate intermediate leads to side product formation and further reduces synthetic efficiency.^5^ Therefore, efficient catalytic methods for the asymmetric synthesis of these heterocyclic amino acids remain highly desirable to the pharmaceutical and agrochemical industries.

**Scheme 1.**
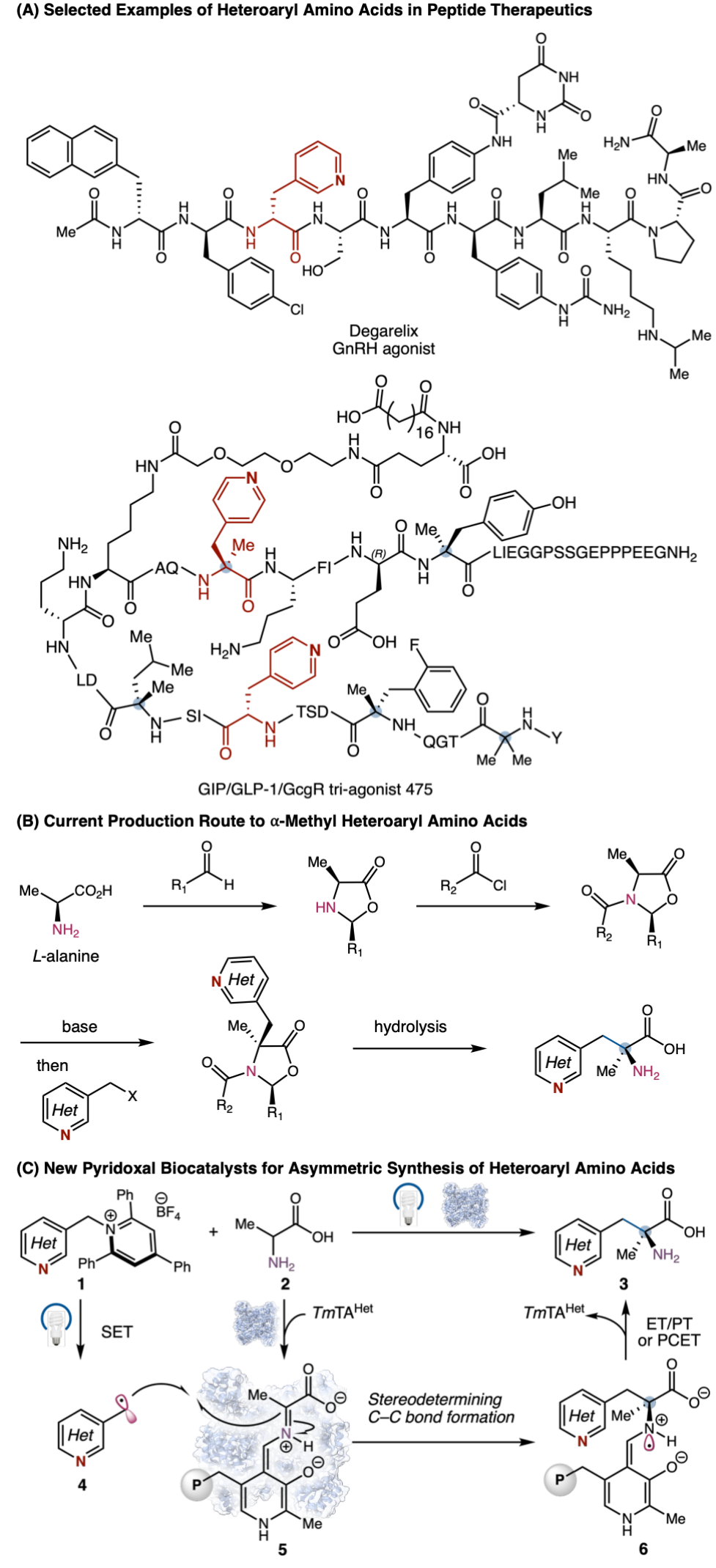
Threonine Aldolase-Catalyzed Asymmetric Synthesis of Heterocyclic Amino Acids with a Tetrasubstituted Stereocenter.

To address this challenge, radical-mediated C–C bond formation provides an attractive alternative for the efficient construction of sterically hindered products due to the intrinsically high levels of activity of open-shell intermediates.^6^ However, in contrast to closed-shell chemistry, catalytic asymmetric free radical reactions, particularly intermolecular ones, have remained a daunting task due to the challenge of imposing stereocontrol over highly reactive radical intermediates. Over the past decade, radical biocatalysis has emerged as a promising solution for taming radical intermediates for asymmetric catalysis.^7,8,9,10^ By confining open-shell intermediates within the enzyme active site, repurposed radical enzymes are capable of exerting excellent stereocontrol over otherwise challenging C–C bond formation. Among the state-of-the-art biocatalysis systems, pyridoxal 5’-phosphate (PLP)-dependent enzymes afford a general toolbox for stereoselective amino acid synthesis.^11,12,13,14^ In particular, a range of PLP enzymes stabilizes the quinonoid intermediate,^15^ allowing the α-functionalization of simple amino acid substrates for the stereoselective synthesis of α-substituted amino acids.

In 2023, through mechanism-guided repurposing of PLP-dependent tryptophan synthases and photoredox-enabled radical generation, our group introduced the first example of unnatural radical pyridoxal reactivity, allowing intermolecular C–C bond-forming reactions to occur with excellent stereocontrol.^16^ Since then, our group has been generalizing the concept of pyridoxal radical biocatalysis to a diverse array of complexity-generating, intermolecular C–C coupling processes by engaging a variety of PLP-dependent enzymes that operate through distinct PLP covalent intermediates, including threonine aldolases and aspartate decarboxylases.^17^ Although prior studies from our laboratory and others have enabled access to α-tri and tetrasubstituted amino acids,^18^ the efficiency of photobiocatalytic synthesis of heterocyclic amino acids has remained low, likely due to the altered electronic properties of heterocycles compared to their non-heterocyclic counterparts. Furthermore, in part due to the modest enzymatic activities currently available and the challenges associated with large-scale photobiocatalytic synthesis, to date, the vast majority of prior studies in this field have been limited to small-scale, proof-of-concept demonstrations. Thus, a critical bottleneck in contemporary photobiocatalysis lies in the development of efficient biocatalysts and proper photoreactors to fully unlock the potential of this emerging enzyme technology for use in the pharmaceutical industry.

To address these critical barriers, herein, we report the development of highly efficient PLP biocatalysts for the scalable enantioselective synthesis of heterocyclic amino acids possessing a fully substituted α-carbon (Scheme 1(C)). Mechanistically, based on previous studies,^18c^ we propose that photoinduced single electron reduction of the heteroaryl Katritzky salt **1** affords a heteroarylmethyl radical **4**. This radical intermediate subsequently enters the enzyme active site and adds to the enzymatic quinonoid species **5** derived from the PLP cofactor and the amino acid substrate **2** in a stereoselective fashion. The resulting delocalized *N*-centered radical **6** is subsequently oxidized through an electron transfer/proton transfer (ET/PT) or a proton-coupled electron transfer (PCET) mechanism to provide the product-bound external aldimine, which finally releases the heteroaryl amino acids product **3** and regenerates the biocatalyst. In this work, directed evolution of wild-type *Thermotoga maritima* threonine aldolase afforded a triple mutant with substantially enhanced activity, allowing various heterocycles, including pyridines, pyrimidines, pyrazines, quinolines, bipyridines, thiazoles, oxazoles, isoxazoles and pyrazoles, to be incorporated into non-canonical amino acids. Our spectroscopic analysis showed enhanced ability of this triple mutant relative to our earlier variants to stabilize and maintain a substantial concentration of the quinonoid intermediate. Through reactor engineering, we further demonstrated a multigram scale synthesis of valuable pyridyl amino acids, demonstrating the potential preparative utility of photobiocatalysis. Furthermore, stable, lyophilized cell-free lysate powder could be conveniently prepared and applied to achieve excellent yields, further showcasing the utility of our methods.

## RESULTS AND DISCUSSION

We commenced this study by examining a model heterocyclic substrate, 6-chloro-3-pyridylmethyl Katritzky salt **1a**, in the photobiocatalytic α-alkylation of racemic DL-alanine **2** (Figure 1). Under standard conditions (440 nm irradiation, 200 mM Tris buffer at pH 9.0, 50 °C, 6 h) with 0.09 mol% enzyme loading, wild-type *Thermotoga maritima* threonine aldolase (*Tm*TA) delivered the corresponding α-pyridylmethylalanine (**3a**) in only 6% yield, although with excellent enantioselectivity (>99:1 e.r.).

**Figure 1.**
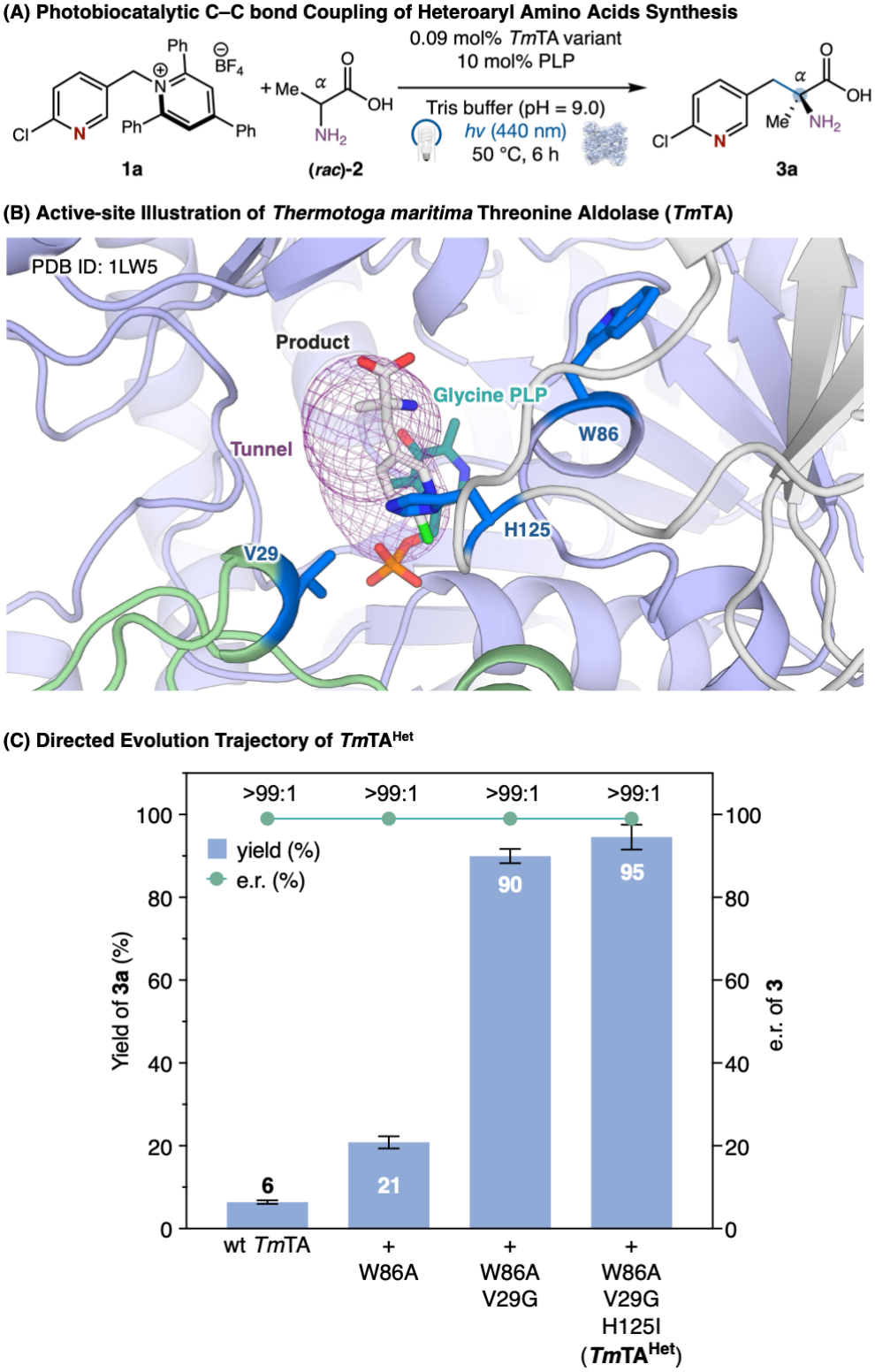
Directed evolution of *Tm*TA via substrate access tunnel engineering for the photobiocatalytic synthesis of heterocyclic α-tetrasubstituted amino acid **3a. (A)** Cross-coupling of Katritzky salt **1a** and (*rac*)-alanine **2.** Reaction conditions: **1a** (3.0 mM), (*rac*)-**2** (30 mM), 0.09 mol% *Tm*TA variant, 10 mol% PLP, 200 mM Tris buffer (pH 9.0), *hv* (440 nm, 2.0 W), 50 °C, 6 h. **(B)** Substrate access tunnel of *Tm*TA (PDB: 1LW5) extending from the protein surface to the PLP cofactor, with the three engineered residues (W86, V29, H125) shown as sticks; glycine substrate and reaction product are modeled in the active site to indicate their relative positions along the tunnel. **(C)** Evolution trajectory of *Tm*TA variants for the conversion of **1a** to **3a**. Yields were determined by LC-MS analysis using L-tryptophan as an internal standard; enantiomeric ratios were determined by chiral HPLC analysis.

With this initial activity, we commenced directed evolution to improve the activity of the enzyme. Inspection of the crystal structure (PDB 1LW5)^19^ of the tetrameric *Tm*TA with CAVER^20^ identified a hydrophobic substrate access channel extending from the protein surface to the PLP-binding site (Figure 1). We reasoned that substrate tunnel engineering could facilitate the transport of the heteroarylmethyl radical and dramatically enhance the enzyme activity. Using the 22c-trick method,^21^ we carried out directed evolution through iterative site-saturation mutagenesis (SSM) and screening by targeting residues from the substrate access tunnel.

This enzyme engineering was conducted in a 96-well plate format, in which gene expression was carried out in a deep-well 96-well plate and photobiocatalysis screening was performed in a 96-position parallel reactor illuminated with a 96-position LED array (445 nm). From the first round of SSM and screening, W86A from the chain B α-helix pointing toward the PLP cofactor emerged as a beneficial mutation, improving the yield of **3a** to 21% while maintaining an excellent enantioselectivity. Using *Tm*TA W86A as the parent, the subsequent round of SSM and screening targeting chain C V29 identified V29G as the key beneficial mutation, significantly increasing yield of **3a** to 90%. Residue 29 resides in the complementary polypeptide chain of the tetrameric *Tm*TA that is distal to the PLP cofactor (Cα ⋯PLP distance = 10.8 Å) but defines the substrate entrance tunnel. Furthermore, a third round of saturation mutagenesis library screening identified a beneficial mutation, H125I (chain D), affording the triple mutant *Tm*TA W86A V29G H125I, which delivered **3a** in 95% yield and >99:1 e.r. at 0.09 mol% enzyme loading. The final triple mutant was designated *Tm*TA^Het^. Throughout the evolution, the e.r. of **3a** remained at >99:1, consistent with stereocontrol being imposed by the conserved active-site machinery rather than by the engineered tunnel residues.

Having established the optimized reaction conditions, we next examined the substrate scope of this heterocyclic amino acid synthesis using a relatively low biocatalyst loading at 0.09 mol% under photochemical conditions (Table 1). We first surveyed the scope of 3-pyridyl substrates, a ubiquitous structural moiety in peptide drugs including GnRH antagonists Cetrorelix, Ganirelix and Degarelix. *Tm*TA^Het^ converted a range of 3-pyridylmethyl Katritzky salts (**1a**–**1f**), including the unsubstituted (**1b**), 6-chloro (**1a**), and 6-methoxy (**1c**) pyridyl substrates, delivering the corresponding ncAAs in excellent yields, total turnover numbers (TTNs) and >99:1 e.r.. 3-Pyridyl Katritzky salts bearing a substituent at the 2- (**1d**), 5- (**1e**), and 6- (**1f**) positions were also readily accommodated by the evolved biocatalyst. It was found that the enzyme similarly accommodated the 4- (**3g**–**3k**) and 2-pyridyl (**3l**) substrates, which have been deployed as a phenylalanine bioisostere across several peptide therapeutic classes, including somatostatin antagonists, opioid receptor SAR studies, and glucagon analogs,^22^ where pyridyl substitution improves aqueous solubility while preserving receptor potency.^23^ The parent 4-pyridyl substrate (**1g**) was among the most efficient examined, and 4-pyridyl salts bearing 2-methyl (**1h**), 3-methyl (**1i**), 3-fluoro (**1j**), and 2-trifluoromethyl (**1k**) substituents were all converted with comparable efficiency. The 2-pyridyl regioisomer (**1l**), the least exploited pyridyl-alanine (Pal) isomer in peptide drug discovery, was also accepted. Across a range of representative substrates including **1a, 1b** and **1g**, lowering the enzyme loading from 0.09 mol% to 0.05 mol% further increased the turnover number to up to 1500 without significantly compromising the yield, indicating the excellent efficiency of our newly evolved PLP biocatalysts under challenging photochemical conditions.

**Table 1.**
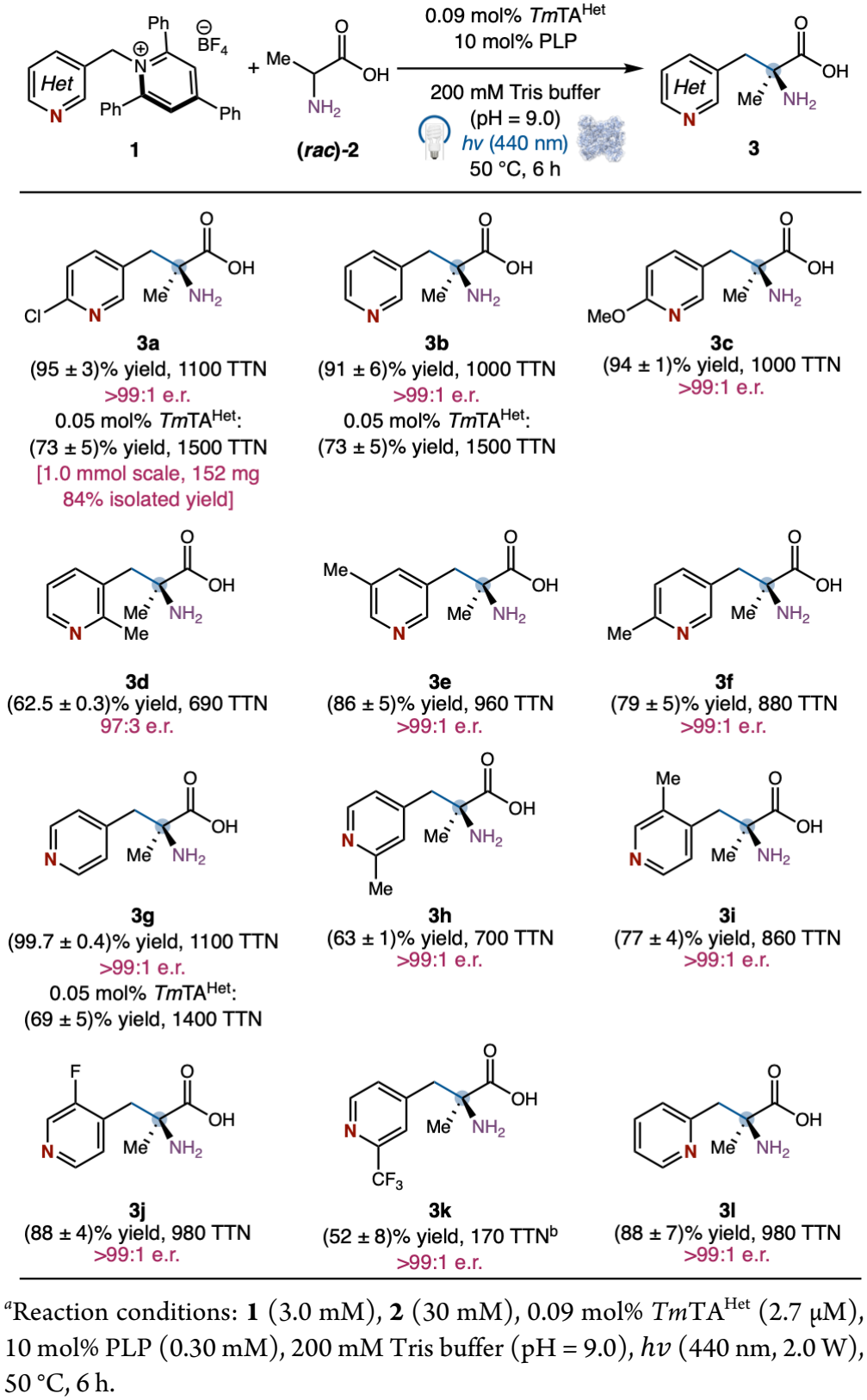
Pyridyl Substrate Scope of *Tm*TA^Het^–Catalyzed Enantioselective C–C Coupling.^*a*^.

| **1** + **(*rac*)-2** | 0.09 mol% *Tm*TA<sup>Het</sup><br>10 mol% PLP<br>200 mM Tris buffer<br>(pH = 9.0)<br>*hv* (440 nm)<br>50 °C, 6 h | **3** |
|---|---|---|
| **3a**<br>(95 ± 3)% yield, 1100 TTN<br>>99:1 e.r.<br>0.05 mol% *Tm*TA<sup>Het</sup>:<br>(73 ± 5)% yield, 1500 TTN<br>[1.0 mmol scale, 152 mg<br>84% isolated yield] | **3b**<br>(91 ± 6)% yield, 1000 TTN<br>>99:1 e.r.<br>0.05 mol% *Tm*TA<sup>Het</sup>:<br>(73 ± 5)% yield, 1500 TTN | **3c**<br>(94 ± 1)% yield, 1000 TTN<br>>99:1 e.r. |
| **3d**<br>(62.5 ± 0.3)% yield, 690 TTN<br>97:3 e.r. | **3e**<br>(86 ± 5)% yield, 960 TTN<br>>99:1 e.r. | **3f**<br>(79 ± 5)% yield, 880 TTN<br>>99:1 e.r. |
| **3g**<br>(99.7 ± 0.4)% yield, 1100 TTN<br>>99:1 e.r.<br>0.05 mol% *Tm*TA<sup>Het</sup>:<br>(69 ± 5)% yield, 1400 TTN | **3h**<br>(63 ± 1)% yield, 700 TTN<br>>99:1 e.r. | **3i**<br>(77 ± 4)% yield, 860 TTN<br>>99:1 e.r. |
| **3j**<br>(88 ± 4)% yield, 980 TTN<br>>99:1 e.r. | **3k**<br>(52 ± 8)% yield, 170 TTN<sup>b</sup><br>>99:1 e.r. | **3l**<br>(88 ± 7)% yield, 980 TTN<br>>99:1 e.r. |

<sup>*a*</sup>Reaction conditions: **1** (3.0 mM), **2** (30 mM), 0.09 mol% *Tm*TA<sup>Het</sup> (2.7 µM), 10 mol% PLP (0.30 mM), 200 mM Tris buffer (pH = 9.0), *hv* (440 nm, 2.0 W), 50 °C, 6 h.

Next, we studied a wider range of nitrogen heterocyclic substrates with broad applications in medicinal chemistry and agrochemistry (Table 2). In addition to pyridyl substrates, the current photobiocatalytic system was also found to be compatible with diazines, including pyrimidines and pyrazines, which represent emerging phenyl bioisosteres in medicinal chemistry to fine tune molecular properties by providing additional hydrogen-bond acceptor capacity and modified lipophilicity. Pyrimidin-5-yl (**1m**) and pyrazin-2-yl (**1n**) Katritzky salts both engaged *Tm*TA^Het^ to furnish the corresponding diazinyl amino acids in excellent yields and enantioselectivities. Fused bicyclic quinolinyl substrate **1o** was also converted to the corresponding amino acid (**3o**) in 89% yield and >99:1 e.r..

**Table 2.**
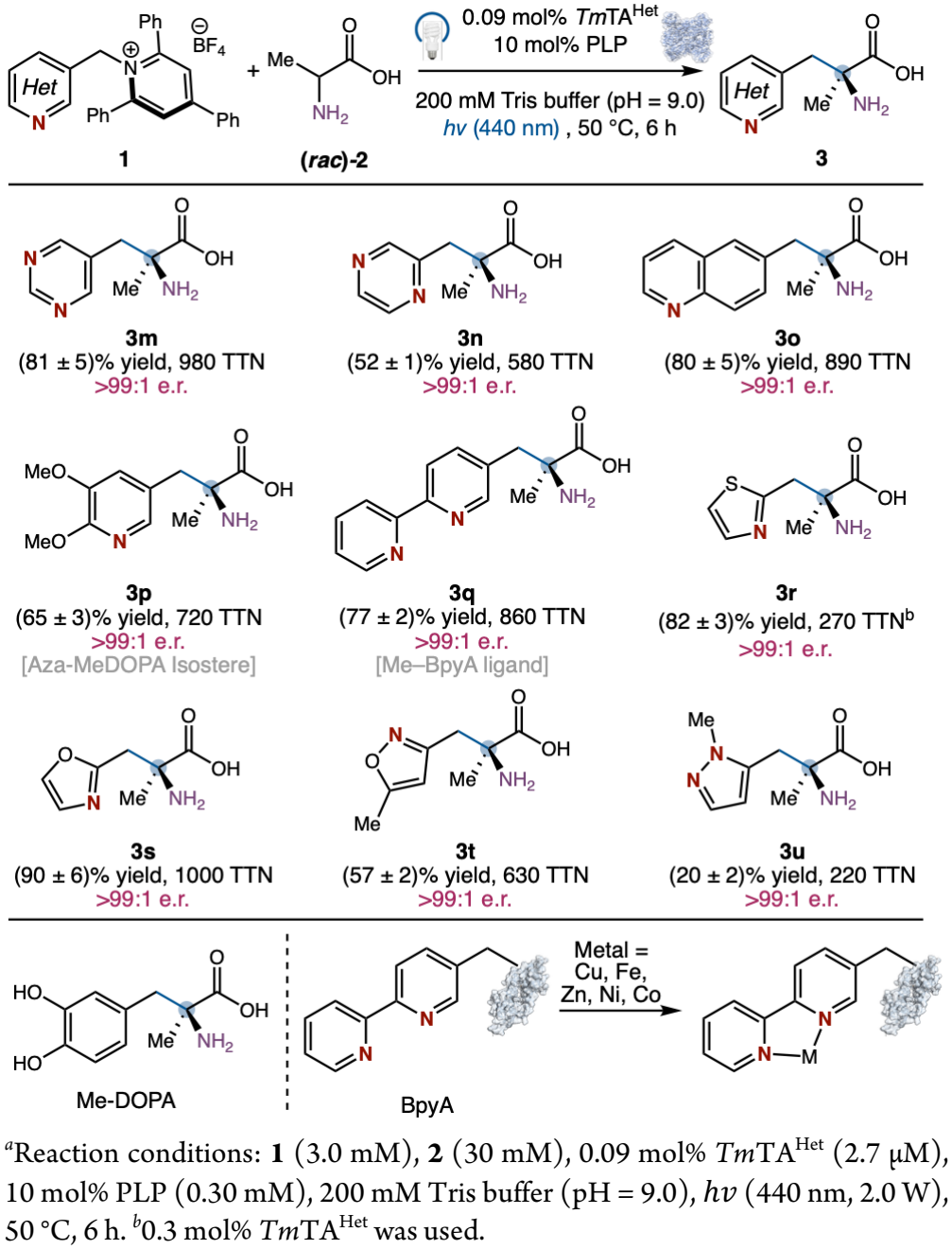
Substrate Scope of *Tm*TA^Het^–Catalyzed Enantioselective Synthesis of Other Heteroaryl Non-Canonical Amino Acids.^*a*^.

| 0.09 mol% *Tm*TA<sup>Het</sup><br>10 mol% PLP<br>200 mM Tris buffer (pH = 9.0)<br>*hv* (440 nm) , 50 °C, 6 h<br>**1** + **(*rac*)-2** → **3** |  |  |
|---|---|---|
| **3m**<br>(81 ± 5)% yield, 980 TTN<br>>99:1 e.r. | **3n**<br>(52 ± 1)% yield, 580 TTN<br>>99:1 e.r. | **3o**<br>(80 ± 5)% yield, 890 TTN<br>>99:1 e.r. |
| **3p**<br>(65 ± 3)% yield, 720 TTN<br>>99:1 e.r.<br>[Aza-MeDOPA Isostere] | **3q**<br>(77 ± 2)% yield, 860 TTN<br>>99:1 e.r.<br>[Me–BpyA ligand] | **3r**<br>(82 ± 3)% yield, 270 TTN<sup>b</sup><br>>99:1 e.r. |
| **3s**<br>(90 ± 6)% yield, 1000 TTN<br>>99:1 e.r. | **3t**<br>(57 ± 2)% yield, 630 TTN<br>>99:1 e.r. | **3u**<br>(20 ± 2)% yield, 220 TTN<br>>99:1 e.r. |
| Me-DOPA | BpyA | Metal =<br>Cu, Fe,<br>Zn, Ni, Co |

<sup>*a*</sup>Reaction conditions: **1** (3.0 mM), **2** (30 mM), 0.09 mol% *Tm*TA<sup>Het</sup> (2.7 µM), 10 mol% PLP (0.30 mM), 200 mM Tris buffer (pH = 9.0), *hv* (440 nm, 2.0 W), 50 °C, 6 h. <sup>*b*</sup>0.3 mol% *Tm*TA<sup>Het</sup> was used.

Additionally, several other biochemically and medicinally useful heterocyclic amino acids could also be prepared using our evolved biocatalysts. The 2,2′-bipyridyl amino acid represents a widely used metal-chelating element in the development of artificial metalloenzymes.^24^ *Tm*TA^Het^ furnished α-2,2′-bipyridylmethylalanine (**3p**) in 77% yield and >99:1 e.r. as a new enantiopure, conformationally rigid analog of β-bipyridylalanine widely used in unnatural amino acid incorporation using the genetic codon expansion method. The CH-to-N analog of α-methyl-DOPA, an antihypertensive drug, could also be prepared in 65% yield and >99:1 e.r. (**3q**). Previous studies established the critical role of α-methyl substitution in α-methyl-DOPA by conferring long-acting central nervous system activity.^25^ Our photobiocatalytic methods allowed access to challenging α-tetrasubstituted nitrogen analogs of α-methyl-DOPA for further medicinal chemistry studies.

Furthermore, this newly developed photobiocatalytic method was compatible with a wide range of challenging and medicinally important five-membered heterocycles. Without additional enzyme engineering, thiazolyl (**1r**), oxazolyl (**1s**), and isoxazolyl (**1t**) Katritzky salts could be readily transformed into the corresponding amino acid products. A pyrazole substrate (**1u**) could also be used to prepare the pyrazolyl amino acid (**3u**) in a moderate yield of 20% with >99:1 e.r.. Together, these results demonstrated the compatibility of a wide range of five- and six-membered nitrogen heterocycles with *Tm*TA^Het^, providing one of the most comprehensive studies of heterocycle transformation in the field of photobiocatalysis, establishing this engineered enzyme as a general solution for the asymmetric synthesis of heteroaryl substituted non-canonical amino acids. Finally, using standard biochemistry equipment in our UCSB laboratory, this photobiocatalytic amino acid synthesis could be conveniently scaled up to a 1.0 mmol scale, providing the ncAA product **3a** in 84% yield (180 mg) and >99:1 e.r., further showcasing the synthetic utility of the current method.

In our substrate scope studies, racemic alanine was used as the substrate to develop a more affordable process. We next examined the kinetic profile of *Tm*TA^Het^ catalyzed transformation of D- and L-alanine as the amino acid donor (Figure 2(A)). It was found that D-alanine underwent much faster conversion than L-alanine with *Tm*TA^Het^. Additionally, control experiments confirmed that D- and L-alanine do not undergo racemization in the presence of *Tm*TA^Het^ both in the presence and absence of visible light irradiation (Table S8). At 30 min, **D-2** afforded **3a** in 54% yield while **L-2** afforded **3a** in only 3% yield, an approximately 18-fold difference in yield at this time point. The reaction with **D-2** progressed rapidly and reached 95% yield after 4 h, while **L-2** afforded **3a** in only 11% yield after 6 h. Across all time points, both donors furnished the same (*S*)-configured product with >99:1 e.r.. Consistent with these results, our UV–visible spectroscopic analysis with *Tm*TA^Het^ (Figure 2(B)) showed a substantially more prominent quinonoid absorption at 500 nm with D-alanine (**D-2**) than with L-alanine (**L-2**). Collectively, these studies indicated that both D- and L-alanines converge on the same quinonoid intermediate through divergent deprotonation mechanisms, with D-alanine reaching this intermediate more rapidly. Once formed, the prochiral quinonoid engages the incoming carbon-centered radical from the same exposed (*Si*)-face, giving rise to enantioconvergent radical C–C coupling. Operationally, this finding allowed the use of inexpensive racemic DL-alanine as the amino acid donor.

**Figure 2.**
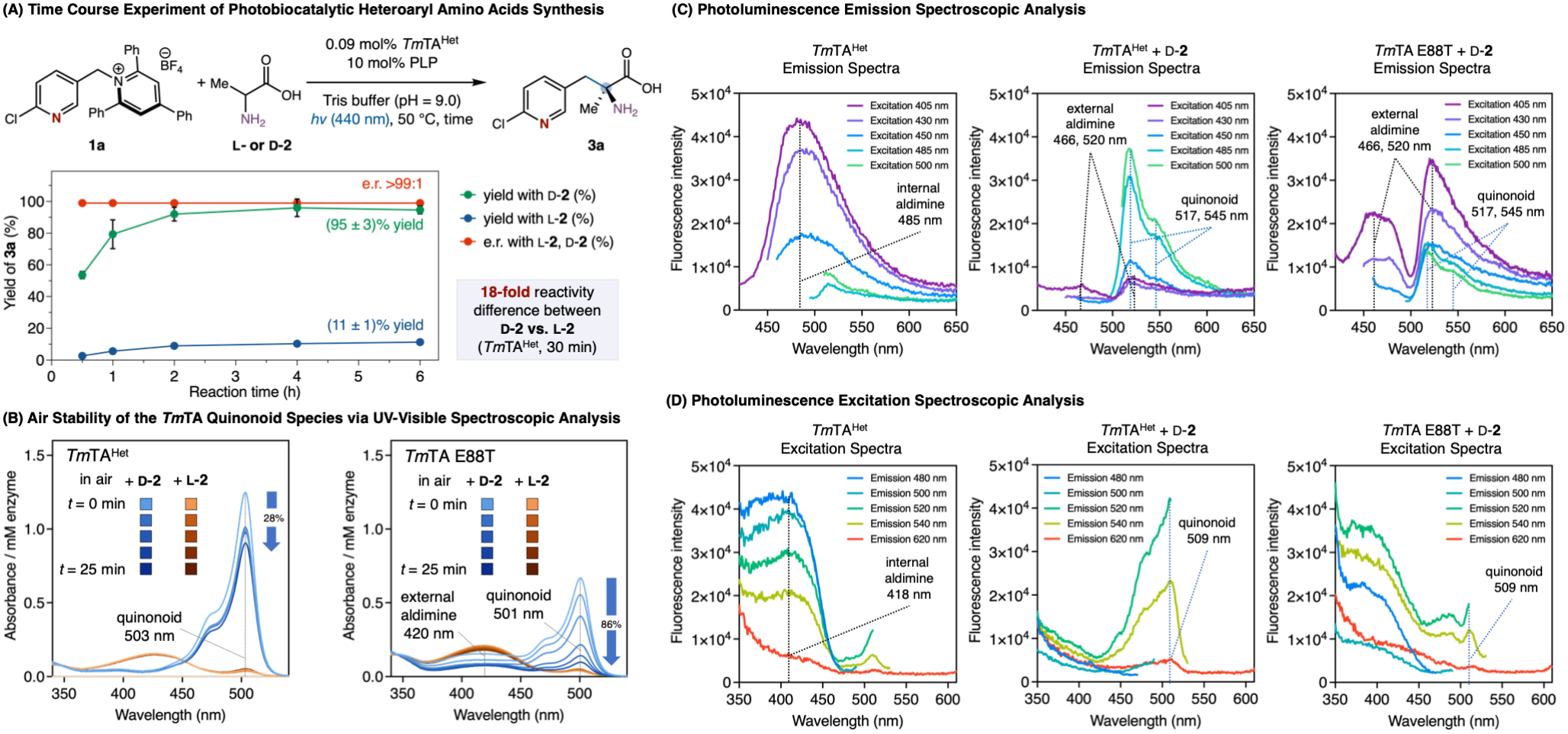
Kinetic and spectroscopic studies of newly engineered *Tm*TA^Het^ and previously developed *Tm*TA E88T.(A) Kinetic profiles of the *Tm*TA^Het^-catalyzed photobiocatalytic heteroaryl amino acids synthesis with **D**- and **L-2.** Reaction conditions: 1a (3.0 mM), (rac)-2 (30 mM), 0.09 mol% TmTAHet, hν (440 nm, 2.0 W), 200 mM Tris buffer (pH = 9.0), DMSO (3.0% v/v), 50 °C, 6.0 h. Yields of **3a** were determined by LCMS analysis using L-tryptophan as an internal standard; error bars represent ± s.d. from independent triplicates. Enantiomeric ratios were determined by chiral HPLC analysis. Each time point corresponds to an independent reaction quenched at the indicated time. (B) UV–visible spectra of the quinonoid intermediate generated by *Tm*TA^Het^ or *Tm*TA E88T upon incubation with **D-2** or **L-2**, recorded every 5 min from *t* = 0 to *t* = 25 min. The *t* = 0 spectrum was acquired on an anaerobically prepared sample; the cuvette was then opened to air and the remaining spectra recorded under aerobic conditions to probe the air stability of the quinonoid. Conditions: *Tm*TA^Het^ or *Tm*TA E88T (4 µL of purified stock diluted to 200 µL), **D-2** or **L-2** (15 mM), 200 mM Tris buffer (pH 9.0), 23 °C, 1 cm path length. To enable comparison between variants, absorbance was normalized to enzyme concentration determined by BCA assay, and reported as absorbance per mM enzyme. (C) Photoluminescence emission spectroscopy analysis of *Tm*TA^Het^ and *Tm*TA E88T. (D) Photoluminescence excitation spectroscopy analysis of *Tm*TA^Het^ and *Tm*TA E88T.

UV–visible spectroscopic analysis of the newly engineered *Tm*TA^Het^ variant and our previously reported *Tm*TA E88T variant revealed several striking differences.^18c^ First, under otherwise identical conditions, when **D-2** was used, the newly evolved *Tm*TA^Het^ (Figure 2(B) left) supported a quinonoid concentration that is approximately 1.7-fold higher than that derived from *Tm*TA E88T (Figure 2(B) right). These results showed that directed evolution enhanced the enzymatic formation and stabilization of the key quinonoid intermediate with *Tm*TA^Het^ (Scheme 2). Second, the quinonoid intermediate formed with *Tm*TA^Het^ was also substantially more air-stable. UV–visible spectroscopy of the freshly and anaerobically prepared quinonoid sample from *Tm*TA E88T showed an absorption band at 501 nm (Figure 2(B), right). Upon exposure to air, the intensity of this quinonoid absorption in *Tm*TA E88T decreased by 86% within 25 min with a first-order decay kinetics (Figure S9), indicating the less well-documented, air-sensitive nature of the *Tm*TA E88T quinonoid. In contrast, the quinonoid intermediate in our newly engineered *Tm*TA^Het^ retained 72% of its signal intensity at 503 nm after exposure to air for 25 min. This enhanced air-tolerance of the quinonoid in *Tm*TA^Het^ may arise from an altered tunnel property that reduces oxygen permeability, or from further quinonoid stabilization within the active site. The enhanced stability and higher steady-state concentration of the reactive PLP quinonoid intermediate in *Tm*TA^Het^ in the presence of the amino acid substrate likely underpin its improved catalytic efficiency and reaction robustness.

To further probe the difference in catalytic efficiency between *Tm*TA^Het^ and our previously reported *Tm*TA E88T,^18c^ a set of photoluminescence experiments at five different excitation and emission wavelengths were performed. In the absence of D-**2**, *Tm*TA^Het^ showed an emission maximum at 485 nm with excitation wavelengths ranging from 405 nm to 450 nm (Figure 2(C), left), consistent with the internal aldimine derived from the PLP and the active-site lysine.^26^ Upon the addition of D-**2** (100 eq) to the enzyme, the emission maximum at 485 nm originating from the internal aldimine reduced by 10-fold under excitation at 405 nm (Figure 2(C), middle), representing the efficient conversion of this internal aldimine intermediate. New emission maxima at 517 and 545 nm were observed when the sample was excited at 485–500 nm (Figure 2(B), left), which was assigned as the quinonoid species. In contrast to *Tm*TA^Het^, under identical conditions in the presence of D-**2** (100 eq), *Tm*TA E88T showed emission maxima at 466 and 520 nm under 405 nm excitation (Figure 2(C), right).^27^ These bands emerged only upon the addition of D-**2** and are distinct from the 485 nm emission of the internal aldimine, and were therefore assigned to the external aldimine species. This external aldimine emission signal is similar to the external aldimine previously studied in aminotransferases.^26^ These data indicated that *Tm*TA^Het^ and *Tm*TA E88T accumulated different PLP covalent intermediates as the predominant species under turnover conditions, with the quinonoid species being the major species in *Tm*TA^Het^ and external aldimine in *Tm*TA E88T.

**Scheme 2.**
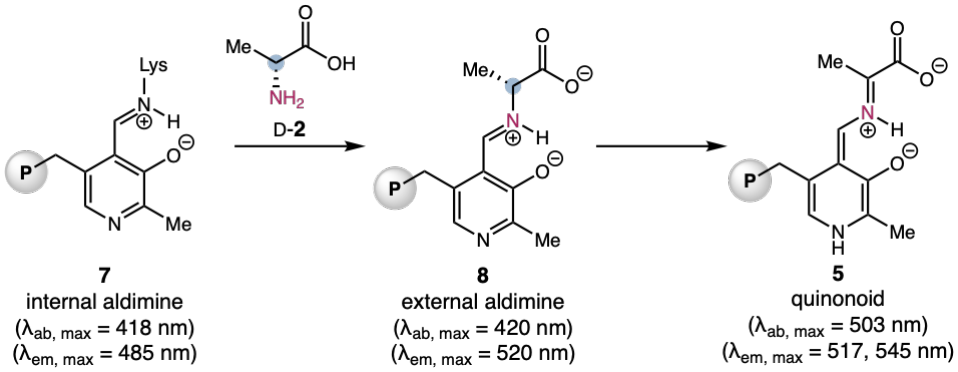
Conversion of PLP Covalent Intermediates Including Internal Aldimine, External Aldimine and Quinonoid in Threonine Aldolase Variants.

Additionally, these assignments were further confirmed by excitation spectroscopy. Monitored at 520 nm, *Tm*TA^Het^ in the absence of D-**2** showed a maximum at 418 nm corresponding to the internal aldimine (Figure 2(D), left). Upon addition of D-**2** (Figure 2(D), middle), the maximum was replaced with a band at 509 nm which tracks the quinonoid absorption at 503 nm (Figure 2(B), left). For *Tm*TA E88T the 509 nm quinonoid band was 1.7-fold weaker, and the 520 nm emission arose primarily from the external aldimine (Figure 2(D), right). The substantially different absorption maxima but similar emission maxima of the external aldimine and quinonoid species indicate a difference in their Stokes shifts (~6000 and ~680 cm^−1^, respectively).

Next, we further characterized the excited-state lifetime of the quinonoid species of *Tm*TA^Het^ and *Tm*TA E88T derived from D-**2** by time-correlated single-photon counting (TCSPC) spectroscopy at an excitation wavelength (λ_ex_) of 488 nm and an emission wavelength (λ_em_) of 520 nm (Figure 3). The excitation wavelength was selected to minimize the interference of the external aldimine species and other PLP covalent intermediates. The TCSPC datasets of both *Tm*TA^Het^ and *Tm*TA E88T were fitted biexponentially, with a fast component shorter than the instrument response factor (IRF) and therefore unresolved, and a slow component of 0.217 and 0.229 ns, respectively. These results showed that the excited-state lifetime of the quinonoid species in both variants is <1 ns, indicating challenging bimolecular diffusional quenching.^28^ Furthermore, the indistinguishable excited-state lifetimes of the quinonoid intermediates in *Tm*TA^Het^ and *Tm*TA E88T suggested that differences in quinonoid excited-state lifetime do not account for their distinct catalytic efficiencies. Together, our spectroscopic analysisshowed that the enhanced accumulation and stability, rather than the excited-state lifetime, of the quinonoid intermediate in *Tm*TA^Het^, account for the improved catalytic efficiency of this newly engineered biocatalyst.

**Figure 3.**
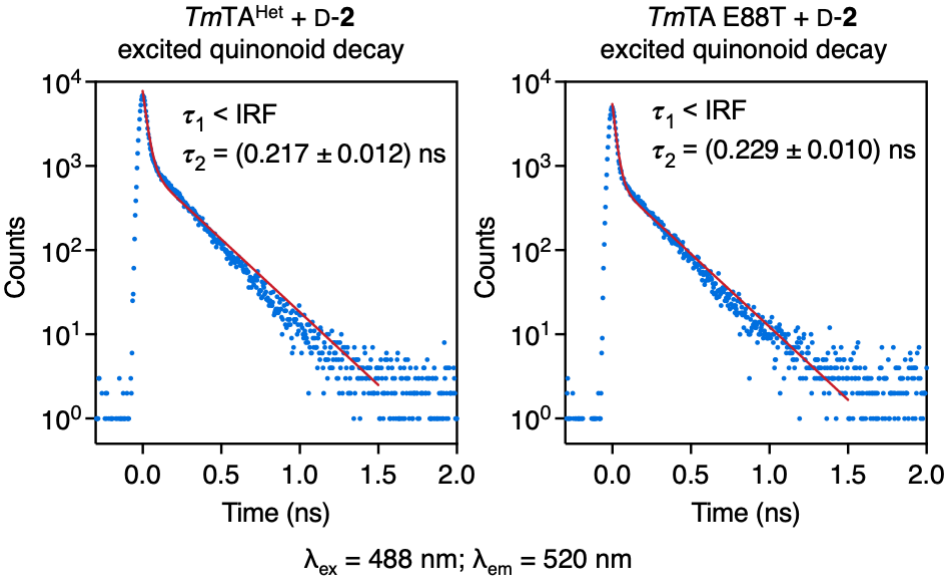
Time-resolved luminescence decay of the quinonoid species derived from *Tm*TA^Het^ and *Tm*TA E88T with D-**2**.

To translate these photobiocatalytic protocols into larger scale biotransformations, we further optimized the operational procedure in our Lilly laboratory. First, we evaluated the activity of *Tm*TA^Het^ in operationally simple form suitable for larger-scale enzymatic synthesis. It was found that photobiotransformations conducted with *E. coli* whole-cell suspensions at OD_600_ of 40 readily converted the heterocyclic Katritzky salt to the corresponding α-methyl heteroaryl amino acid 3a in 98% yield and >99:1 e.r. (Figure 4(A)). To our knowledge, this demonstration constituted a rare example of photobiocatalysis under whole-cell conditions. Second, comparable activity was observed with clarified lysate prepared from the same *E. coli* culture (OD_600_ = 40) overexpressing *Tm*TA^Het^ (Figure 4(B)). Together, these results showed that protein purification is not a prerequisite for efficient and high-yielding photobiocatalytic transformations.

**Figure 4.**
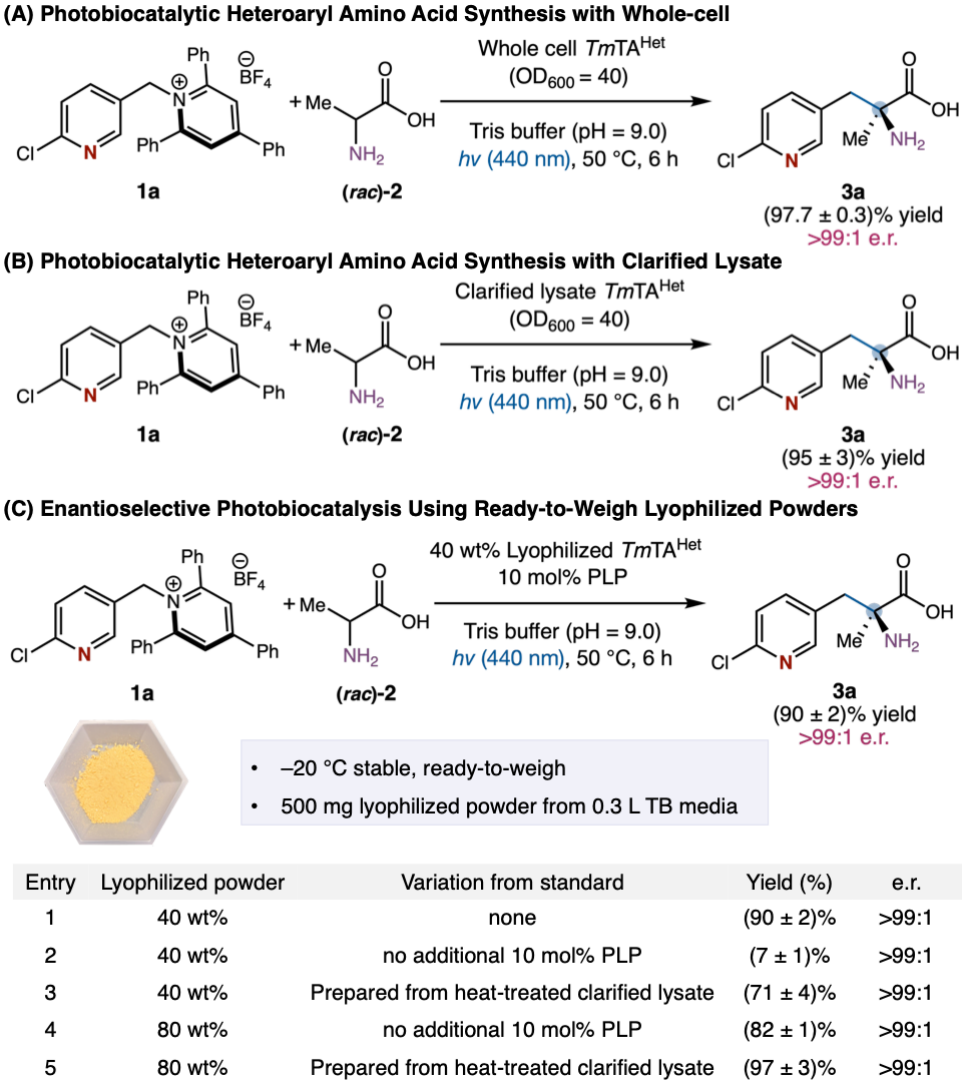
Efficient photobiocatalytic transformation using whole-cell, cell-free lysate, and lyophilized lysate forms of evolved *Tm*TA^Het^. (A) Photobiocatalytic heteroaryl amino acids synthesis with whole-cell (OD_600_ = 40) and (B) with clarified cell-free lysate (OD_600_ = 40) forms of evolved *Tm*TA^Het^. (C) Lyophilized cell-free lysate powder (500 mg obtained from 0.3 L of TB medium), with variations from the standard conditions listed in the table. Reactions were performed with **1a** (3.0 mM), (*rac*)-**2** (30 mM), PLP (0.3 mM, 10 mol%), lyophilized *Tm*TA^Het^ powder (40–80 wt%), 200 mM Tris buffer (pH 9.0), 3.0% (v/v) DMSO, *hv* (440 nm, 2.0 W), 50 °C, 6 h. Yields of **3a** were determined by LCMS analysis using L-tryptophan as an internal standard; values are mean ± s.d. from independent triplicates. Enantiomeric ratios were determined by chiral HPLC analysis. Lyophilized powder loading (wt%) = mass of lyophilized powder used/mass of **1a** × 100%.

While both biocatalyst formats were operationally accessible, whole-cell suspensions and crude lysates are difficult to store, transport, and dispense reproducibly, limiting their utility as off-the-shelf reagents. We therefore evaluated lyophilized powders of cell-free lysates, a practical and widely adopted biocatalyst format by the pharmaceutical industry allowing convenient handling (Figure 4(C)). When 40 wt% of lyophilized powder was used, the reaction reached (90 ± 2)% yield and >99:1 e.r. This level of lyophilized powder loading corresponded to 0.06 mol% biocatalyst as determined by SDS-PAGE analysis using bovine serum albumin as the internal standard (Figures S5 and S6). Omitting the 10 mol% added PLP resulted in a drastically reduced (7 ± 1)% yield (Figure 4(C), entry 2). Nevertheless, increasing the lyophilized enzyme powder loading to 80 wt% restored the yield to (82 ± 1)% in the absence of added PLP (entry 3). We next examined whether the thermostability of *Tm*TA could be exploited to simplify powder preparation. Heat treatment of the clarified lysate prior to lyophilization precipitated the bulk of the *E. coli* endogenous protein. The use of lyophilized powder after heat treatment delivered **3a** in (71 ± 4)% yield at 40 wt% (entry 4) and in (97 ± 3)% yield at 80 wt% loadings, respectively (entry 5). The enantiomeric ratio for all these studies remained >99:1, demonstrating the stereochemical fidelity of *Tm*TA^Het^. These results showed that *Tm*TA^Het^ could be deployed as a ready-to-weigh lyophilized powder that delivered full conversion and >99:1 e.r. without compromising the catalytic performance. This operationally simple format lowered the practical barrier to adopting photobiocatalysis and positioned *Tm*TA^Het^ as a practical off-the-shelf catalyst for the synthesis of heterocyclic amino acids in a medicinal and synthetic chemistry setting.

To further demonstrate the utility of this photobiocatalytic transformation for preparative-scale synthesis relevant to pharmaceutical chemistry, we constructed a 2 L batch photoreactor equipped with mechanical stirring and visible-light irradiation with three Kessil LED lamps (456 nm, Figure 5). In preparative scale synthesis, the progressive accumulation of the water insoluble 2,4,6-triphenylpyridine byproduct attenuated light penetration, thereby limiting substrate conversion at increased substrate loadings. To overcome this limitation, we developed an in-line filtration system that continuously removed the insoluble byproduct while maintaining both the reaction volume and catalyst concentration throughout the reaction (Figure 5, left).^30^ A polyethersulfone (PES) membrane was selected because it retained the byproduct while allowing the enzyme and amino acid product to pass through, thereby minimizing product and catalyst loss. Indeed, LC-MS analysis of the 2.76 g filter cake showed 2,4,6-triphenylpyridine as the main (>97%) byproduct, indicating effective removal of this insoluble byproduct. With this recirculating setup, a 10.0 g-scale photobiocatalytic reaction of Katritzky salt **1g** was successfully carried out, delivering 2.28 g of amino acid **3g** in 65% yield. To our knowledge, this study represents the largest scale new-to-nature photobiocatalytic reaction reported to date. Given the simplicity and ready scalability of this photobioreactor design, these results highlighted the potential of adapting photobiocatalysis as practical methods for preparative synthesis in the pharmaceutical industry.

**Figure 5.**
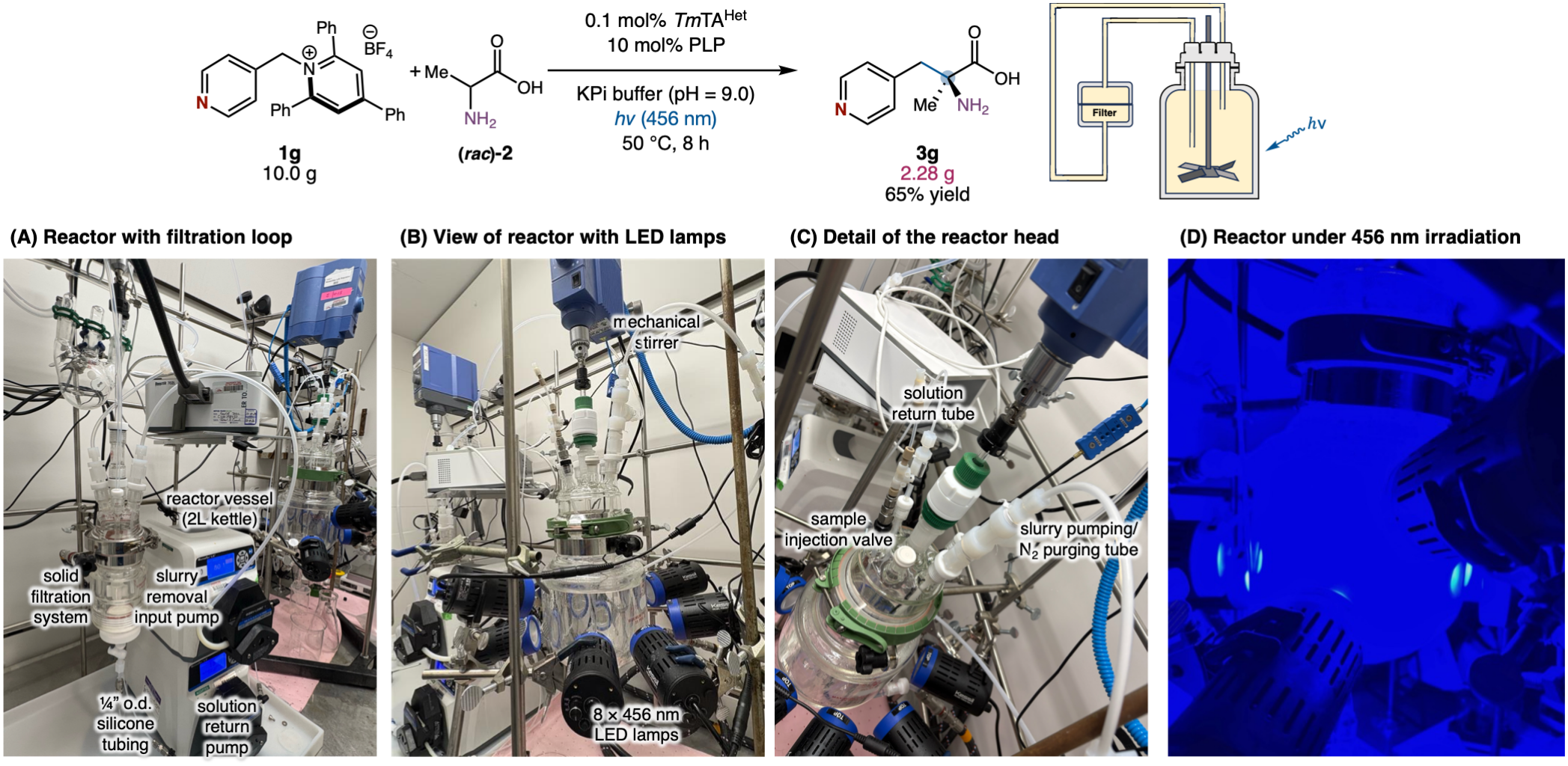
In-line filtration photobioreactor for the preparative-scale synthesis of heterocyclic amino acid **3g.** (A) 2 L jacketed reactor vessel with 100 mL filter reactor for in-line continuous removal of solid byproduct equipped with a slurry removal input pump and a solution return pump. (B) the view of the assembled reactor with the overhead mechanical stirrer equipped with 8 × 456 nm LED lamps (40 W). (C) detail of the reactor head, showing the sample injection valve, the solution return line, and the combined slurry-transfer and N_2_-purge line that maintains an inert atmosphere throughout the photobiocatalytic reaction. (D) reactor under 456 nm irradiation during operation. Reactions were performed with **1a** (15.0 mM), D-**2** (45 mM), purified *Tm*TA^Het^ (1.5 µM), 200 mM KPi buffer (pH = 9.0), 15.0% (v/v) DMSO, *hv* (456 nm, 8 × 34 W), 50 °C, 8 h. Yields of **3g** were determined by LCMS analysis using authentic **3g** as an internal standard, see the SI for reaction setup and analytical details.

To elucidate how the beneficial mutations introduced by directed evolution enhance catalytic activity, we performed density functional theory (DFT) calculations and classical molecular dynamics (MD) simulations (see Supporting Information for Computational Details). Using a truncated model of the PLP cofactor, DFT calculations reveal that the addition of the pyridylmethyl radical to the quinonoid intermediate is kinetically facile, proceeding through a transition state with an activation free energy of 7.4 kcal/mol relative to the quinonoid and free radical species (Figure 6(A)). Although the protein environment is not explicitly considered, our previous calculations using theozyme and cofactor-only models showed comparable activation enthalpies for the benzyl radical addition,^18a^ supporting a low intrinsic barrier for this step. The low radical addition barrier suggests that the improved enzyme activity likely arises from enhanced quinonoid formation and stabilization as well as radical transport within the enzyme tunnel. We therefore performed MD simulations to investigate how the mutations affect radical binding and access to the enzymatic PLP quinonoid intermediate (Figures 6(B) and 6(C)). As unrestrained simulation of a related enzyme variant led to rapid dissociation of the radical from the enzyme-bound quinonoid intermediate,^18e^ we restrained the distance between the radical’s benzylic carbon and the quinonoid Cα atom to 2.6–2.8 Å, based on the DFT-computed transition state geometry. These restrained MD simulations allowed the examination of radical positioning and enzyme-radical interactions prior to radical addition. Analysis of MD simulation results revealed similar overall radical-enzyme contact patterns in *Tm*TA^Het^ and wt *Tm*TA, with slightly higher average numbers of contacts for certain residues in wt *Tm*TA (Figure S16). These results suggest that a greater number of radical-enzyme contacts near the reactive center does not account for the enhanced activity of *Tm*TA^Het^. Further analysis of the substrate entrance tunnel revealed that both the V29G’ (in chain B) and H125I’’ (in chain C) mutations broaden the tunnel. CAVER analysis of snapshots extracted from the restrained MD trajectories revealed a larger average tunnel bottleneck radius in *Tm*TA^Het^ than in wt *Tm*TA (1.39 ± 0.07 versus 1.18 ± 0.09 Å), accompanied by a shorter average tunnel length (5.32 ± 2.30 Å versus 6.65 ± 2.33 Å) (Figure 6). Classical MD simulations of the enzyme quinonoid intermediate further support this conclusion, showing that the beneficial mutations likewise produce a broader substrate entrance tunnel (Figures S17). Although the calculated bottleneck radii do not directly establish radical passage, the larger tunnel dimensions in *Tm*TA^Het^ suggest improved accessibility to the active site. In addition, analysis of the loop dynamics further revealed that the chain C loop (residues 122–126), located near the tunnel entrance, is less flexible in *Tm*TA^Het^ than in wt *Tm*TA (Figure S16). In particular, residue 125 exhibits reduced fluctuations in *Tm*TA^Het^ (RMSF 0.88 Å), whereas the greater loop flexibility in wt *Tm*TA (RMSF 1.64 Å) may allow conformations that partially obstruct the tunnel entrance. This observation is consistent with the experimentally established importance of V29G and H125I in improving the reaction yield (Figure 1(C)), underscoring the critical role of substrate tunnel engineering in enzyme activity.

**Figure 6.**
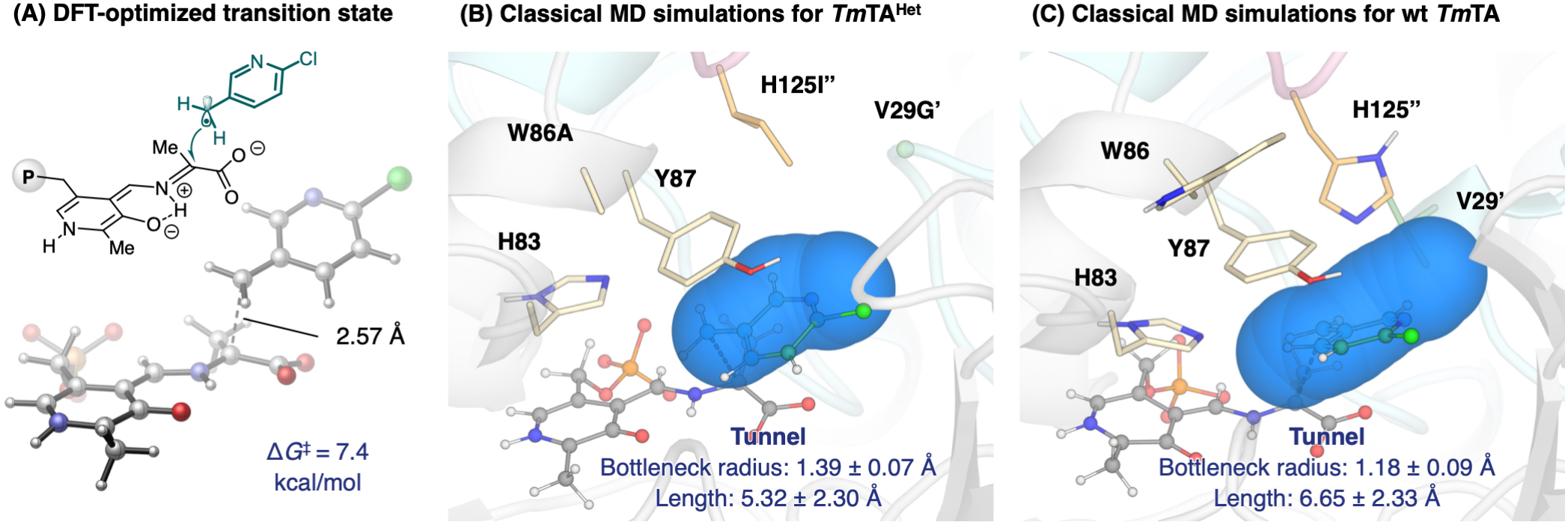
Computational studies. (A) DFT-optimized transition state for the radical addition of pyridylmethyl radical to quinonoid intermediate using a truncated PLP model. Activation free energy is relative to quinonoid species and the radical. (B) Restrained MD simulation for the radical addition to enzyme-bound quinonoid intermediate in *Tm*TA^Het^. (C) Restrained MD simulation for the radical addition to enzyme-bound quinonoid intermediate in wt *Tm*TA. Substrate entrance tunnels were analyzed on 160 snapshots extracted every 5 ns from the final 800 ns of the restrained MD trajectories using CAVER Analyst 2.0.^29^ The radical was excluded in the tunnel analysis. For clarity, only the substrate entrance tunnels identified in the most populated conformations are shown in panels B and C.

## CONCLUSION

In summary, we have developed an efficient photobiocatalytic method for the asymmetric synthesis of heteroaryl non-canonical amino acids bearing a fully substituted α-stereogenic center through the directed evolution of a PLP-dependent threonine aldolase. Substrate-tunnel engineering furnished a highly active biocatalyst capable of intermolecular radical C–C bond formation with excellent stereocontrol across a broad range of medicinally relevant heterocycles. Mechanistic studies combining spectroscopy, density functional theory, and molecular dynamics simulations revealed that directed evolution enhances catalytic efficiency by promoting quinonoid formation and stabilization while expanding the substrate-access tunnel to facilitate radical transport into the active site. Furthermore, operationally simple whole-cell, clarified lysate, and lyophilized catalyst formats, together with a scalable photoreactor, demonstrated the preparative utility of this photobiocatalytic transformation with potential application in the pharmaceutical industry. More broadly, this work established substrate-tunnel engineering as a powerful strategy for improving pyridoxal radical biocatalysis and expanded the scope of enzymatic intermolecular radical C–C bond formation for the asymmetric synthesis of pharmaceutically valuable amino acids.

## Supporting information

Tim_Ke_Heteroaryl_ncAAs_SI

## ASSOCIATED CONTENT

### Supporting Information

Experimental procedures, DNA and protein sequences, characterization data, HPLC traces and NMR spectra (PDF).

The Supporting Information is available free of charge on the ACS Publications website.

## ACKNOWLEDGMENT

Biocatalysis research is supported by the National Institutes of Health (R01EB036084 to Y.Y.) and Eli Lilly (J.W. and Y.Y.). Computational studies are supported by the National Science Foundation (CHE-2400087 to P.L.). Materials property characterization is supported by the Army Research Office (W911NF-24-2-0246). Y.Y. is an Alfred P. Sloan Research Fellow (FG-2024-22244), a Camille Dreyfus Teacher-Scholar Awardee (TC-25-084), a David & Lucile Packard Fellow (2023-76169) and a Howard Hughes Medical Institute Freeman Hrabowski Scholar. Computational studies were carried out at the University of Pittsburgh Center for Research Computing and Data and through allocations CHE-140139 and CHE-260005 from the Advanced Cyberinfrastructure Coordination Ecosystem: Services & Support (ACCESS) program, supported by NSF award numbers OAC-2117681, OAC-1928147, and OAC-1928224. We thank Dr. Tian-Ci Wang (University of California Santa Barbara) for preliminary studies.

