## Supplementary material for "Scalable Photobiocatalytic Asymmetric Synthesis of Heterocyclic Non-Canonical Amino Acids": Tim_Ke_Heteroaryl_ncAAs_SI

*Corresponding author.

Email: wang_jiang@lilly.com; pengliu@pitt.edu; yang@chem.ucsb.edu

### Table of Contents


I. General methods ... 3

II. General experimental and analytical procedures ... 9

III. Lyophilized powder enzyme preparation and concentration determination ... 18

IV. Directed evolution of *Tm*TA$^{Het}$ variants ... 22

V. Selected further results for reaction development ... 28

VI. UV-Visible Spectroscopy Analysis, Emission, Excitation Spectrum and Time-Correlated Single-Photon Counting Experiment ... 34

VII. DNA and protein sequences ... 41

VIII. Synthesis and characterization of substrates ... 45

IX. Synthesis and characterization of products ... 54

X. HPLC calibration curves of amino acid products ... 69

XI. HPLC traces for enantiomeric ratio determination and Fmoc–OSu derivatization ... 80

XII. Computational studies ... 101

XIII. References ... 109

XIV. $^{1}H$, $^{13}C$, $^{11}B$, $^{19}F$ NMR spectra of compounds ... 113

### I. General methods

**General.** All biocatalytic reactions were performed in a 1-dram vial (14 × 45 mm, 4 mL, VWR) with magnetic stirring (500 rpm) using Shanghai 3S Technology Co., Ltd parallel photoreactor (AF2 model) as the visible light source or in shell vials (8 x 30 mm, 0.8 mL, Thomas Scientific) using 96-well array (Lumidox® II 96-Position Discovery LED Array 445nm-Indigo). Unless otherwise noted, all chemicals and reagents were obtained from commercial suppliers (Sigma Aldrich, VWR, Alfa Aesar, Combi Blocks, Ambeed, Oakwood, and Enamine) and used without further purification. Silica gel chromatography was carried out using AMD Silica Gel 60, 230-400 mesh. $^1H$ and $^{13}C$ NMR spectra were recorded on a Bruker 400 or 500 MHz or a Varian 600 MHz nuclear magnetic resonance spectrometer in DMSO-$d_6$, $D_2O$+HCl or methanol-$d_4$ ($CD_3OD$) ppm. $^{19}F$ NMR and $^{11}B$ NMR spectra (where applicable) were recorded on a Bruker 400 or 500 MHz instrument ($^1H$ decoupled). Data for $^1H$ NMR are reported as follows: chemical shift (δ: ppm), multiplicity (s = singlet, d = doublet, t = triplet, q = quartet, p = pentet, sext = sextet, m = multiplet, dd = doublet of doublets, dt = doublet of triplets, ddd = doublet of doublet of doublets, brs = broad singlet), coupling constant (Hz), integration. Sonication on a small scale was performed using a BioLogics ultrasonic homogenizer (model 150VT) equipped with a stepped microtip. Sonication on a large scale was performed using a Qsonica Q500 sonicator equipped with a standard probe (tip diameter = ½’’). High-resolution mass spectrometry data was obtained at the Mass Spectrometry Facilities at the University of California Santa Barbara. High-resolution accurate mass (HRAM) ESI data was analyzed on a Waters LCT Premier mass spectrometer with a LEAP PAL autosampler with isocratic MeOH flow (no column; direct injection). Molecular formulas (MF) were validated by lock mass calibration to sodiated polyethylene glycol polymer or sodiated monoethyl ether polyethylene glycol polymer standards. High-resolution accurate mass (HRAM) EI data was acquired using a Waters LCT Premier time-of-flight (TOF) mass spectrometer. Masses of positively charged ions were calibrated using a methanol solution of polyethylene glycol or polyethylene glycol monomethyl ether as an internal standard. All samples were dissolved in methanol and were directly infused unless otherwise noted. Synthetic reactions were monitored by thin layer chromatography (TLC, Silicycle TLG-R10014BK-323 gel plates) using a UV-lamp or an appropriate TLC stain for visualization. UV-vis spectra were collected on a UV1800 Shimadzu spectrophotometer.

*E. coli* cells were grown using Luria-Bertani medium (Miller’s LB Broth with 10 g/L NaCl) (LB) with 0.05 mg/mL kanamycin ($LB_{kan}$). Primer sequences for site-directed mutagenesis and site-saturation mutagenesis are provided below. T5 exonuclease, Phusion DNA polymerase, and *Taq* DNA ligase were purchased from New England Biolabs (NEB, Ipswich, MA). Potassium Phosphate Buffer (abbreviated as KPi buffer) was used as a buffering system for protein purification and storage unless otherwise specified.

**Chromatography.** Analytical reverse phase high performance liquid chromatography-mass spectrometry (HPLC-MS) was carried out using a Shimazu-2040C 3D Plus with a 2020 MS detector and a Kromasil 100-5-C18 column (4.6 × 50 mm, 5 μm) with water (0.1% formic acid) and acetonitrile (0.1% formic acid) as the mobile phase. Yields were determined by calibration curves using L-tryptophan as the internal standard. The enantiomeric ratios (e.r.’s) of non-canonical amino acid products were determined by two Chiralpak ZWIX(–) columns connected in series (4.0 x 250 mm, 3 micron) from Daicel or determined by chiral HPLC derivation with Fmoc-OSu as described below.

**Reverse-phase HPLC calibration curve development.** Stock solutions of authentic products (30 mM in $CH_3CN$/1 M aq. HCl (v:v = 1:1)) and internal standard (L-tryptophan) (100 mM in $CH_3CN$/1 M aq. HCl (v:v = 1:1)) were freshly prepared. To a 1.5 mL microcentrifuge tube were added 30 μL of internal standard stock solution (3.0 μmol), 20, 40, 60, 80 and 100 μL of product stock solution was added to each tube, respectively, followed by the addition of 950, 930, 910, 890 and 870 μL $CH_3CN$/1 M aq. HCl to make the total volume to be 1.00 mL. The mixture was vortexed (20 s for 3 times) to ensure good mixing. The mixture was transferred to a 1.5 mL glass vial for HPLC analysis. The calibration curves detailed below plot product yield (y-axis) against the ratio of the peak area of the product to the peak area of the internal standard from HPLC analysis (x-axis). In the development of calibration curves, care was taken such that the concentration of calibration curve samples was close to analyte samples.

**Cloning, site-directed mutagenesis and site-saturation mutagenesis.** pET-28a(+) was used as the cloning and expression vector for L-threonine aldolase (TA) from *Thermotoga maritima* (*Tm*TA), including *Tm*TA W86A, *Tm*TA W86A V29G, *Tm*TA W86A V29G H125I and other mutants of pyridoxal phosphate (PLP)-dependent enzymes described in this study. Genes of PLP-dependent enzymes were codon optimized and purchased from GeneralBiol as plasmids using pET-28a(+) as the cloning vector. The gene of interest (GOI) was cloned into pET-28a(+) between restriction sites *Nde*I and *Hind*III to include a 6X His tag and a thrombin site at the N terminus. Site-directed mutagenesis was carried out using the overlap extension polymerase chain reaction (PCR). Site-saturation mutagenesis was performed using the “22c-trick” method as described by Kille et al.[1] The PCR products were DpnI digested, gel purified, and ligated using the in-house prepared Gibson mix. This Gibson mix was prepared using 5X isothermal (ISO) reaction buffer (25% PEG-8000, 500 mM Tris-HCl pH 7.5, 50 mM $MgCl_2$, 50 mM DTT, 1 mM each of the dNTPs, and 5 mM NAD), T5 exonuclease, Phusion DNA polymerase, and *Taq* DNA ligase. The ligation mixture was used directly to transform electrocompetent *E. coli* strain *E. cloni* BL21(DE3) cells (Lucigen).

**Expression and purification of *Thermotoga maritima* threonine aldolase (*Tm*TA)**: A single colony from $LB_{kan}$ agar plate was picked using a sterile toothpick and cultured in $LB_{kan}$ medium (25 mL) at 37 °C and 230 rpm overnight. This preculture was used to inoculate 1 L of $TB_{kan}$ medium (v/v = 3.0%) in a 4 L Erlenmeyer flask, and the expression culture was incubated at 37 °C and 200 rpm for ca. 3 h until the $OD_{600}$ reached ca. 2.0. The culture was cooled on ice for 20 min and induced with 0.5 mM isopropyl-$\beta$-D-thiogalatopyranoside (IPTG) (final concentration). Gene expression was conducted at 20 °C and 200 rpm for 20 h. *E. coli* cells were harvested by centrifugation at 4 °C and 6,000 *g* for 10 min using a Thermo Scientific Sorvall Lynx 6000 superspeed centrifuge. The cell pellet was then directly used for cell lysis and protein purification.

For protein purification, the cell pellets were suspended in HisTrap buffer A (25 mM KPi, 100 mM NaCl, 20 mM imidazole, pH = 8.0, ca. 2–3 mL buffer A was added to 1 g of wet cell pellet), followed by the addition of a PLP stock solution (10 mM in 50 mM KPi buffer, pH = 8.0) to a final PLP concentration of 0.2 mM. The cell suspension was transferred to a 120 mL stainless steel beaker and lysed by sonication using a Qsonica Q500 sonicator equipped with a standard probe (tip diameter = ½’’). Cell lysis conditions: 45% amplitude, 2 secs on, 4 secs off, 36 min in total (sonication time: 12 min). To pellet the cell debris, lysates were centrifuged using a Lynx 6000 superspeed centrifuge (15,000 g, 60 min, 4 °C). Threonine aldolases containing an N-terminal 6×His tag were purified with a Ni-NTA column (5 mL HisTrap HP, GE Healthcare, Piscataway, NJ) using an AKTA Start protein purification system (GE healthcare). Proteins were eluted on a linear gradient from Histrap buffer A (25 mM KPi, 100 mM NaCl, 20 mM imidazole, pH 8.0) to Histrap buffer B (25 mM KPi, 100 mM NaCl, 500 mM imidazole, pH 8.0) over 10 column volumes

(CVs). Proteins eluted at an imidazole concentration of ca. 200 mM. Fractions containing the threonine aldolase variant were combined, followed by the addition of a PLP stock solution (10 mM PLP in 50 mM KPi buffer, pH 8.0) to a final PLP concentration of 0.2 mM. The enzyme solution was concentrated and subjected to three rounds of buffer exchange using the storage buffer (buffer C, 200 mM KPi, pH = 8.0) using an ultracentrifugal filter (10 kDa molecular weight cutoff, Amicon Ultra, Sigma Millipore) to remove excess salt and imidazole. Protein concentration was measured with the bicinchoninic acid (BCA) assay and normalized to ca. 40 mg/mL for storage. Typically, 1 L of $TB_{kan}$ expression culture provides ca. 100 mg *Tm*TA variant. Concentrated proteins were aliquoted and flash-frozen in liquid $N_2$ and stored at –80 °C until further use. 10% glycerol (final concentration) was added to the final storage buffer to enhance long-term protein stability upon storage.

**PLP concentration determination**. The concentration of holo PLP enzymes was also determined by PLP-specific UV-visible assays. 75 μL 0.2 M NaOH solution was added to a solution of purified PLP enzyme (5.0 μL) and carefully mixed. The solution was transformed into a quartz cuvette for UV-vis spectroscopic analysis. PLP concentration ($c$) was determined using the Beer-Lambert law $A = \varepsilon \cdot c \cdot l$. The extinction coefficient $\varepsilon$ of PLP is 6600 $M^{-1}cm^{-1}$ at 390 nm.[2] For PLP enzymes prepared using the procedure described above, the PLP cofactor loading (holo enzyme content) was (100 ± 10)%.

**Expression of *Tm*TA variants in 96-well plates.** Single colonies from $LB_{kan}$ agar plates were picked using sterile toothpicks and cultured in deep-well 96-well plates containing $LB_{kan}$ (400 μL/well) at 37 °C and 250 rpm shaking (12–14 h) in an Eppendorf Innova 44R shaker. $TB_{kan}$ (950 μL/well) in a deep-well 96-well plate was then inoculated with an aliquot (50 μL/well) of these overnight cultures and allowed to shake for 3.0 h at 37 °C and 250 rpm. The plates were cooled on ice for 20 min and the cultures were induced with 0.5 mM isopropyl β-D-1-thiogalactopyranoside (IPTG). Expression was conducted at 20 °C, 220 rpm for 20 h.

**Reaction screening in 96-well plate format.** *E. coli* (*E. cloni* BL21(DE3)) cells in deep-well 96-well plates were pelleted (3,000 *g*, 3 min, 4 °C) using an Eppendorf tabletop centrifuge 5910R and resuspended in 200 mM Tris buffer (400 μL/well) by gentle shaking using a Fisher Scientific microplate shaker (800 rpm, 5 min). Then a PLP stock solution (20 μL per well, 2 mM in 200 mM KPi buffer, pH = 8.0) was added. The cell suspension was lysed by sonication using a Qsonica

Q500 sonicator equipped with a 24-tip horn. In each round of sonication, cell suspensions in a total of 24 wells in a 96-well plate were lysed. For example, in first round of sonication, wells A1, A3, A5, …, A11; C1, C3, C5, …, C11; E1, E3, E5, …, E11; G1, G3, G5, …, and G11 were sonicated. To lyse the cell suspensions in the 96-well plate, four iterations of sonication using this 24-tip horn were required. Cell lysis conditions: 45% amplitude, 2 secs on, 4 secs off, 3 min in total (sonication time: 1 min). To pellet the cell debris, lysates were centrifuged using an Eppendorf 5910R tabletop centrifuge (4000 *g*, 30 min, 4 °C). Using an Eppendorf Xplorer 12-channel electronic pipette (50–1000 µL), the clarified cell-free lysates (400 µL per well) were then added to shell vials (400 µL) in a Paradox 96-position reactor from Analytical Sales (Lumidox® II 96-Position Discovery LED Array 445nm-Indigo) and transferred into a Coy anaerobic chamber. In the Coy chamber, 40 µL amino acid substrate (e.g., DL-alanine) (1 M in degassed 200 mM Tris buffer, pH = 9.0) and 40 µL of the Katritzky substrate (100 mM in degassed DMSO) were added into each well using an Eppendorf Xplorer 12-channel pipette (final concentration of the picolyl pyridinium substrate was 4.0 mM). The 96-position Paradox parallel reactor was illuminated with a 445 nm Lumidox 96-position LED array from Analytical Sales (85 mW) and shaken on a Corning digital microplate shaker at room temperature and 380 rpm. After 3 h, the 96-well plate was taken out of the anaerobic chamber and the analytical scale reactions were worked up following the appropriate method below.

**Activity screening and enantioselectivity screening using LC-MS.** After 3 h, a solution of 1.0 mM L-tryptophan (internal standard) in a mixed solvent system (1 M, HCl/MeCN = 1:1, 400 µL) was added using an Eppendorf Xplorer 12-channel, 50–1000 µL electronic pipette. The reaction mixture was pipetted up and down using the Eppendorf 12-channel pipette several times to ensure complete mixing. This mixture (1000 µL per well) was then transferred to a new deep-well 96-well plate and spun down using an Eppendorf 5910R tabletop centrifuge (4500 *g*, 30 min) to completely precipitate the solid from the liquid layer. The supernatant (300 µL per well) was transferred to 500 µL vial inserts using an Eppendorf Xplorer, 12-channel, 15–300 µL electronic pipette. The inserts were then placed in 1.5 mL vials and analyzed by reverse-phase LC-MS analysis. A representative LC-MS analysis method is as follows: Agilent Poroshell 120, EC-C18 column (4.6 × 50 mm, 4 µm), flow rate = 0.70 mL/min, hold at 5% $CH_3CN$ (0.1% formic acid) in $ddH_2O$ (0.1% formic acid) for 3.0 min, ramp up to 95% $CH_3CN$ (0.1% formic acid) in $ddH_2O$ (0.1%

formic acid) over 1.0 min, hold at 95% $CH_3CN$ (0.1% formic acid) in $H_2O$ (0.1% formic acid) for 2.0 min.

**Reactor equipped with in-line filtration system for preparative scale.** The reactor setup used in 10 g (20 mmol) scale experiments consists of a 2 L borosilicate glass baffled jacketed kettle reactor equipped with an overhead stirrer and a 4-blade, 38 mm O.D. agitator (reactor vessel). Irradiation was provided by 8 × 34 W Kessil PR 160L-456nm blue LED lamps, positioned around the reactor vessel at a distance of 2 cm. The reactor assembly was shielded using blue-light-absorbing tint film to minimize stray light during operation. Reaction temperature was regulated by means of recirculating independently controlled heat transfer fluid. A 100 mL jacketed borosilicate glass filter reactor was used for byproduct collection (filter assembly). Pumping was facilitated using two peristaltic pumps. The reaction slurry was continuously pumped from the reaction vessel to the top of the solid byproduct collection filter reactor; filter suction and return of the clarified solution to the irradiation vessel were facilitated using a second peristaltic pump and a polyethersulfone (PES) membrane filter, 8.0 Micron, 47 mm (SterliTech SKU: PES8047100) was used as filter to remove the solid byproduct. Positive $N_2$ pressure to the reactor vessel and the filter vessel was applied through regulated $N_2$ inlet lines, with venting through separate outlet ports.

### II. General experimental and analytical procedures

**General experimental procedure for photobiocatalytic synthesis of heterocyclic amino acids with purified enzyme.** In a Coy anaerobic chamber, the following stock solutions were prepared: Katritzky salt **1** (100 mM in degassed DMSO), DL-alanine (1.0 M in degassed 200 mM KPi buffer, pH = 8.0), PLP (10 mM in 200 mM KPi buffer, pH = 8.0). To a one-dram vial containing a stir bar was sequentially added 30.0 µL Katritzky salt **1** stock solution, 30.0 µL amino acid **2** stock solution, 30.0 µL PLP stock solution, 900 µL Tris buffer (200 mM pH = 9.0). In the anaerobic chamber, the threonine aldolase variant $\textit{Tm}\text{TA}^{\text{Het}}$ (*Tm*TA W86A V29G H125I, ca. 30 mg/mL, 44.0 µL) was diluted with 836 µL KPi buffer (200 mM, pH = 8.0). This was a 20X dilution. To the reaction vial was added ca. 44.0 µL freshly diluted *Tm*TA W86A V29G H125I solution. The total reaction volume was 1.0 mL; the final concentrations of each reaction component were as follows: 30.0 mM amino acid **2**, 3.0 mM Katritzky salt **1**, 300 µM PLP, and 1.5 µM $\textit{Tm}\text{TA}^{\text{Het}}$. The reaction vial was then sealed with a Teflon-liner cap and removed from the Coy anaerobic chamber. The reaction mixture was allowed to stir at 500 rpm and 50 °C and illuminated in a 3S Photoreactor (440 nm, 2000 mW) purchased from Shanghai 3S Technology for 12 h.

**General experimental procedure for photobiocatalytic synthesis of heterocyclic amino acids with lyophilized clarified powder.** In a Coy anaerobic chamber, the following stock solutions were prepared: Katritzky salt **1** (100 mM in degassed DMSO), D-alanine (1.0 M in degassed 200 mM KPi buffer, pH = 8.0), PLP (10 mM in 200 mM KPi buffer, pH = 8.0), lyophilized powder (10 mg/mL in 200 mM KPi buffer, pH = 8.0). To a one-dram vial containing a stir bar was sequentially added 30.0 µL Katritzky salt **1** stock solution, 30.0 µL amino acid **2** stock solution, 30.0 µL PLP stock solution, 850 µL Tris buffer (200 mM pH = 9.0). To the reaction vial was added 60 µL freshly diluted lyophilized *Tm*TA W86A V29G H125I stock solution. The total reaction volume was 1.0 mL; the final concentrations of each reaction component were as follows: 30.0 mM amino acid **2**, 3.0 mM Katritzky salt **1**, 300 µM PLP, and 40 wt% lyophilized *Tm*TA W86A V29G H125I powder. The reaction vial was then sealed with a Teflon-liner cap and removed from the Coy anaerobic chamber. The reaction mixture was allowed to stir at 500 rpm and 50 °C and illuminated in a 3S Photoreactor (440 nm, 2000 mW) purchased from Shanghai 3S Technology for 12 h.

**Yield determination.** Upon completion, the reaction mixture was quenched with 1 mL of $CH_3CN$/1 M aq. HCl (v:v = 1:1). 30.0 μL of a stock solution of L-tryptophan (100 mM in $CH_3CN$/1 M aq. HCl) was then added as the internal standard. After vigorous mixing, ca. 2.0 mL of reaction mixture was transferred into a 2.0 mL Eppendorf tube and centrifuged at 15,000 rpm for 15 min. The supernatant was analyzed by LC-MS. The yield was determined by LC-MS analysis using L-tryptophan as the internal standard using a freshly determined calibration curve. The remaining reaction mixture was then used for the determination of enantiomeric ratio by chiral HPLC analysis as detailed below. A representative LC-MS analysis method is as follows: Kromasil 1005-C18 column (4.6 × 50 mm, 5 μm), flow rate = 0.70 mL/min, hold at 2% $CH_3CN$ (0.1% formic acid) in $H_2O$ (0.1% formic acid) for 12.0 min, ramp up to 95% $CH_3CN$ (0.1% formic acid) in $H_2O$ (0.1% formic acid) over 1.0 min, hold at 95% $CH_3CN$ (0.1% formic acid) in $H_2O$ (0.1% formic acid) for 2.0 min.

**Determination of enantiomeric ratio (e.r.) of α,α-disubstituted α-amino acids using Fmoc-OSu derivatization and normal phase chiral HPLC analysis or using Chiralpak ZWIX(–) column.** Marfey’s analysis was found to be ineffective in the transformation of α-tetrasubstituted amino acids and low conversions were observed despite our attempts to optimize this process. To accurately determine the enantiomeric ratio of the α,α-disubstituted α-amino acids, a 0.15 mmol scale photobiocatalytic reaction was set up and purified using the procedure detailed below. Fmoc–OSu was used to transform these α,α-disubstituted α-amino acids into their *N*-Fmoc protected products. The enantiomeric ratios of these Fmoc-protected amino acids were determined by chiral normal phase HPLC analysis.

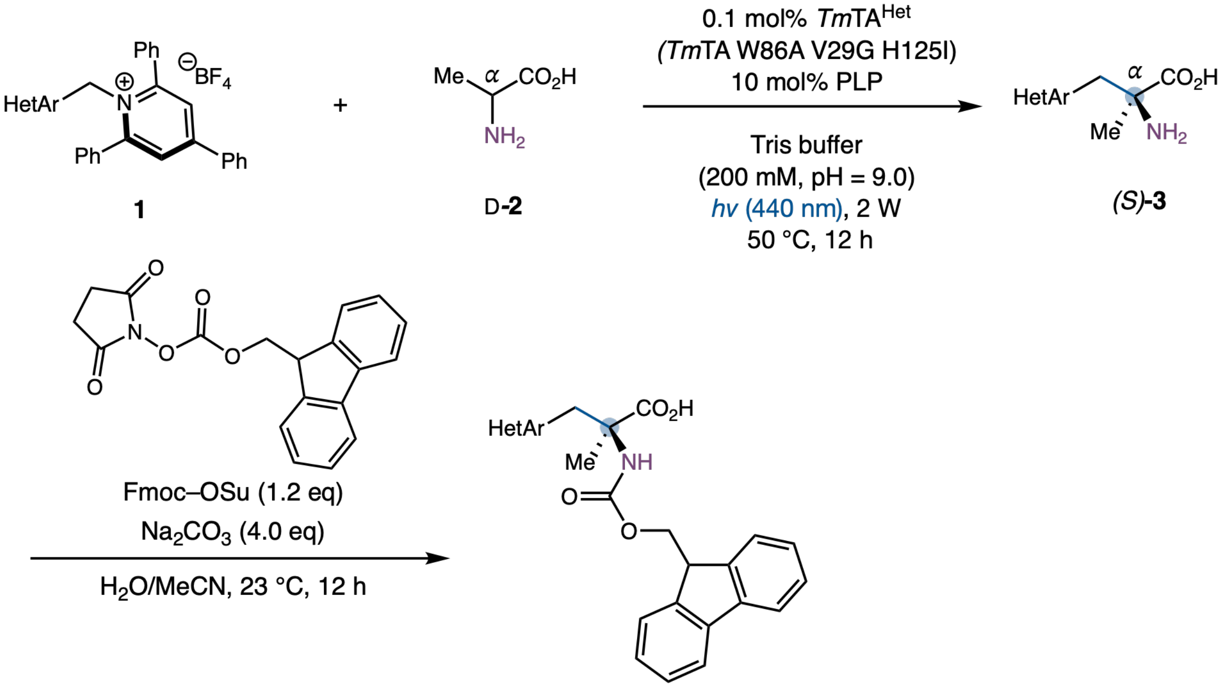


**Experimental procedure.** In a Coy anaerobic chamber, the following stock solutions were prepared: Katritzky salt **1** (40 mM in degassed DMSO), D-alanine **2** (400 mM in degassed 200 mM KPi buffer, pH = 9.0), PLP (50 mM in 200 mM KPi buffer, pH = 9.0). To a 20 mL scintillation vial containing a stir bar was sequentially added 3.75 mL Katritzky salt **1** stock solution, 750 μL D-alanine **2** stock solution, 300 μL PLP stock solution, 12 mL KPi buffer (200 mM pH = 9.0). In the anaerobic chamber, to the reaction vial was added threonine aldolase variant *Tm*$TA^{Het}$ (*Tm*TA W86A V29G H125I, ca. 30 mg/mL, 198 μL) (the volume of the enzyme stock solution is dependent on the concentration of the specific enzyme sample). The total reaction volume was 15 mL; the final concentrations of each reaction component were as follows: 20 mM D-alanine **2**, 10 mM Katritzky salt **1**, 1 mM PLP, and 10 μM *Tm*$TA^{Het}$. The reaction vial was then sealed with a Teflon-liner cap and removed from the Coy anaerobic chamber. The reaction mixture was allowed to stir at 500 rpm and 50 °C and illuminated in a 3S Photoreactor (440 nm, 2000 mW) for 12 h. The reaction mixture was then quenched with 1 M HCl (10 mL) and MeCN (10 mL) and centrifuged (23 °C, 30 min, 4500 rpm). The supernatant was concentrated *in vacuo* with the aid of a rotary evaporator. Approximately 10 mL of water was added to resuspend the mixture. The resulting mixture was centrifuged (23 °C, 30 min, 4500 rpm) and loaded onto a C18 column (40 g cartridge) that had been equilibrated to water. The column was first washed with 5 column volumes (CV) of water to remove excessive salts. Then, the product was eluted with a gradient of 0% to

100% MeCN in water over 15 CVs with a flow rate of 15 mL/min. Fractions were analyzed by LC-MS, and product-containing fractions were combined and concentrated *in vacuo* to give the amino acid product (*S*)-**3**.

To a one-dram vial containing a stir bar were added the respective α-tetrasubstituted amino acid (*S*)-**3** (150 μmol), 660 mM aq. $Na_2CO_3$ (4 equiv, 900 μL) and a stock solution of 9-fluorenylmethyl-succinimidyl carbonate (Fmoc–OSu, 1.2 equiv, 360 μL, 500 mM in acetonitrile). The reaction mixture was allowed to stir at room temperature for 12 h. The reaction mixture was diluted with 1:1 $H_2O$/acetonitrile. The resulting mixture was centrifuged (4500 rpm, 30 min) to remove the insoluble fraction. The supernatant was concentrated *in vacuo* with the aid of a rotary evaporator, diluted with $H_2O$, and further purified with C18 column with the aid of a Biotage Select Enkel to afford the desired derivatized compound as white solid, which was dissolved in MeOH (1.0 mL) and analyzed by chiral HPLC.

A representative chiral HPLC analysis method is as follows: CHIRALCEL IC column (4.6 mm × 25 cm, 5 micron), 90:10 hexanes: EtOH (0.1% trifluoroacetic acid (TFA)), flow rate = 1.0 mL/min, monitoring wavelength = 260 nm, 40 °C, 30 min.

### General Procedure for the preparation of non-canonical amino acids on a 1 mmol scale

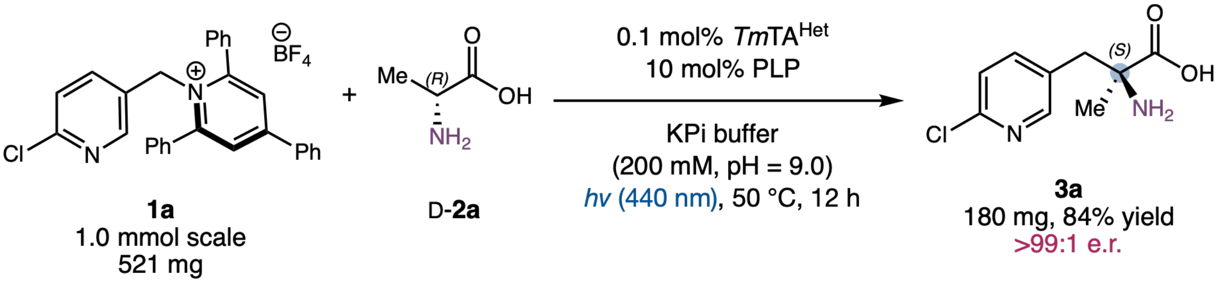


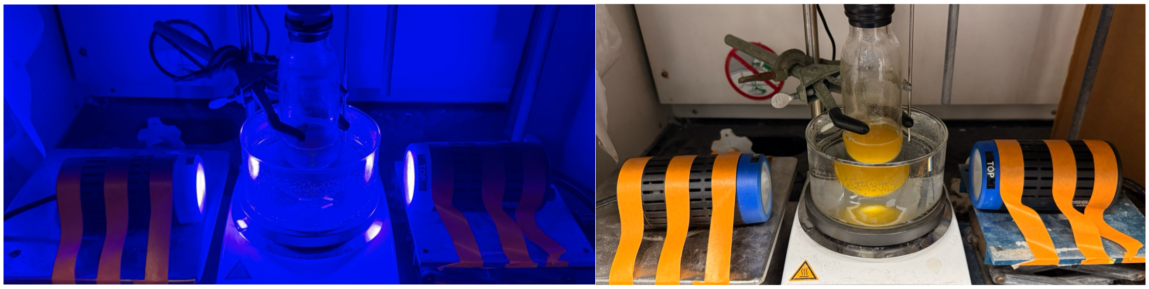


**Figure S1.** 1.0 mmol scale photobiocatalytic synthesis of heteroaryl α,α-disubstituted-α-amino acid (*S*)-**3a**.

**General Procedure.** *Tm*$TA^{Het}$ (*Tm*TA W86A V29G H125I, ca. 42 mg/mL, 1 mL/tube) was thawed from –80 °C freezer and kept on ice. In a Coy anaerobic chamber, the following stock solutions were prepared: Katritzky salt (42 mM in degassed DMSO), D-alanine (1.2 M in degassed 200 mM KPi buffer, pH = 9.0), PLP (100 mM in 200 mM KPi buffer, pH = 9.0). To a 250 mL round bottom flask equipped with a stir bar were added 200 mM KPi buffer (50 mL, pH = 9.0), 23.5 mL Katritzky salt stock solution, 2.5 mL D-alanine stock solution, 1.0 mL PLP stock solution and 989 μL *Tm*$TA^{Het}$ enzyme solution (ca. 42 mg/mL). The total reaction volume was 77.0 mL; the final concentrations of each reaction component were as follows: 13 mM Katritzky salt, 39 mM D-alanine, 1.3 mM PLP, and 13 μM *Tm*$TA^{Het}$. The reaction tube was then sealed and removed from the Coy anaerobic chamber and submerged in a water bath preheated to 50 °C. The reaction mixture was allowed to stir at 500 rpm and 50 °C and illuminated with two Kessil LED lamps (440 nm, 45 W, 100% intensity) for 12 h. The reaction mixture was then quenched with 1 M HCl (50 mL) and MeCN (50 mL) and centrifuged (10 °C, 10 min, 8,000 rpm). The supernatant was concentrated *in vacuo* with the aid of a rotary evaporator. Approximately 60 mL of water was added to resuspend the mixture. The resulting mixture was centrifuged (room temperature, 30 min, 4500 rpm) and loaded onto a C18 column (100 g cartridge) that had been equilibrated to water.

The column was first washed with 5 column volumes (CV) of water to remove excessive salts. Then, the product was eluted with a gradient of 0% to 100% MeCN in water over 15 CVs with a flow rate of 15 mL/min. Fractions were analyzed by LC-MS, and product-containing fractions were combined and concentrated *in vacuo* to give the amino acid product. Product **3a** was isolated as an HCl adduct as an off-white solid (180 mg, 84% yield).

### General Procedure for the preparation of non-canonical amino acids on a 20 mmol scale

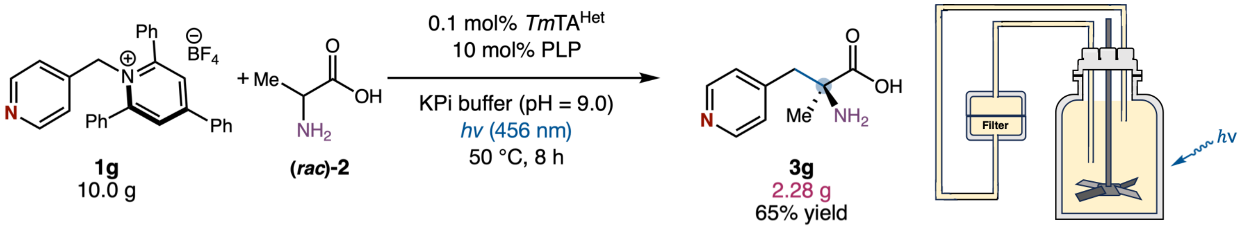


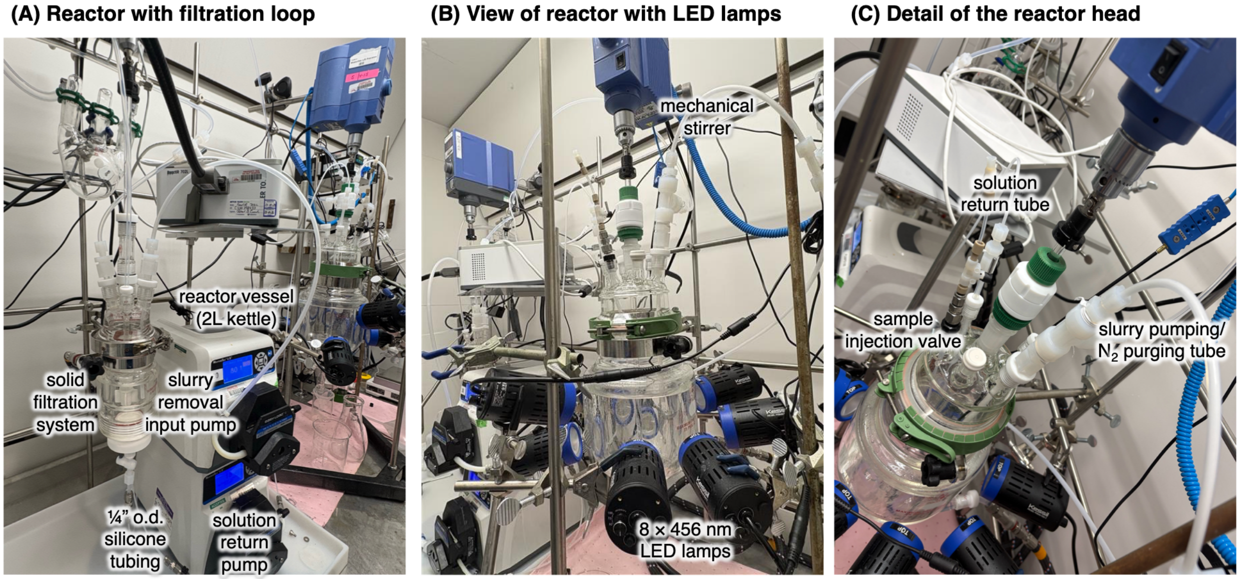


**Figure S2.** In-line filtration photobioreactor for the preparative-scale synthesis of **3g**.

*Tm*$TA^{Het}$ (*Tm*TA W86A V29G H125I, ca. 42 mg/mL, 0.5 mL/tube) was thawed from –80 °C freezer and kept on ice. In a Coy anaerobic chamber, the following stock solutions were prepared: Katritzky salt **1g** (50 mM in degassed DMSO), D-alanine (1.0 M in degassed 200 mM KPi buffer, pH = 8.0), PLP (30 mM in 200 mM KPi buffer, pH = 8.0). The stock solution of *Tm*$TA^{Het}$ (207.6 µM in 200 mM KPi buffer, pH = 8.0) was prepared and sealed under an inert atmosphere before use. To a 2 L jacketed glass photoreactor equipped with an overhead stirrer, thermocouple, $N_2$ inlet/outlet, and a recirculation loop to an externally irradiated flow module were added 200 mM KPi buffer (729 mL, pH = 9.0), 61.7 mL D-alanine stock solution, 68.6 mL PLP stock solution. The resulting yellow aqueous solution (859 mL) was stirred until the mixture become homogeneous (**Figure S2**). To this mixture was then added 411 mL Katritzky salt **1g** stock solution in single portion, providing a homogeneous solution of total volume 1271 mL (32.4% v/v DMSO). The vessel was then sealed and the reaction mixture was sparged with $N_2$ under positive pressure for 1 h while the jacket temperature was ramped to 50 °C. Sparging was maintained throughout the temperature equilibration. The reaction mixture was then added 100 mL freshly prepared *Tm*$TA^{Het}$ enzyme solution against positive $N_2$ flow in single portion. The total reaction volume was 1371 mL; the final concentrations of each reaction component were as follows: 15 mM Katritzky salt, 45 mM D-alanine, 1.5 mM PLP, and 15 μM *Tm*$TA^{Het}$. Irradiation (456 nm) was initiated, followed immediately by the recirculation pump (**Figure S3**). The reaction was maintained at 50 °C under positive $N_2$ with continuous recirculation and irradiation for 8 h, after which the lamps were switched off and the reactor was discharged. The crude mixture was filtered to remove precipitated solids (2,4,6-triphenylpyridine and denatured protein); the filter cake was washed and the washings combined with the filtrate for assay.

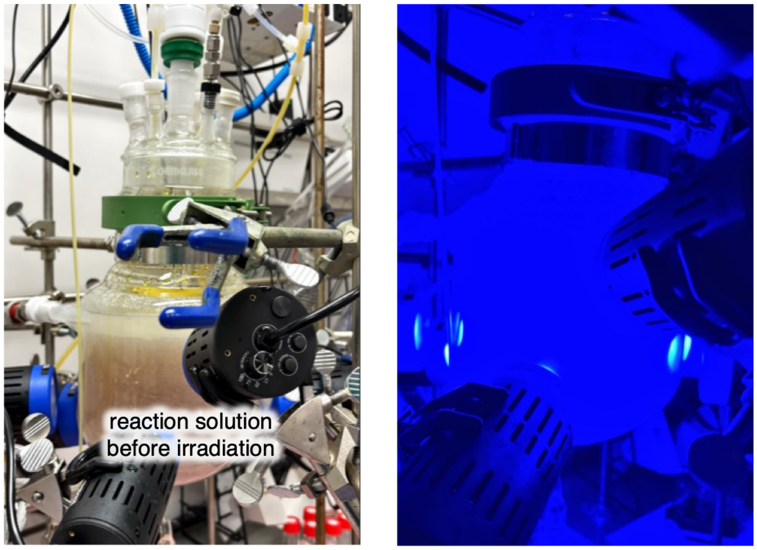


**Figure S3.** Left: 20 mmol reaction setup prior to irradiation; Right: Reaction irradiated with 8 × 34 W Kessil PR 160L-456nm blue LED lamps.

The combined reaction stream was assayed by reverse-phase HPLC against an authentic sample of the non-canonical heteroaryl amino acid **3g**. The reverse-phase high performance liquid chromatography (HPLC) was carried out using a Waters I-Class and a Waters HSS T3 column (2.1 × 100 mm, 1.8 μm) with 10 mM ammonium acetate in water (mobile phase A) and acetonitrile (mobile phase B) at a flow rate of 0.4 mL/min and a column temperature of 40 °C. The analysis was performed using following gradient: 0–1.0 min, 0% mobile phase B; 1.0–2.75 min, 0 to 8% mobile phase B; 2.75–7.00 min, 8 to 95% mobile phase B; 7.00-8.00 min, 95% mobile phase B;

8.00–8.10 min, 95 to 0% mobile phase B; 8.10–10.00 min, 0% mobile phase B. The measured concentration of **3g** was 1.67 mg/mL, corresponding to 2.28 g (12.7 mmol, 65% yield).

### III. Lyophilized powder enzyme preparation and concentration determination

#### Preparation of lyophilized powder of cell-free lysates

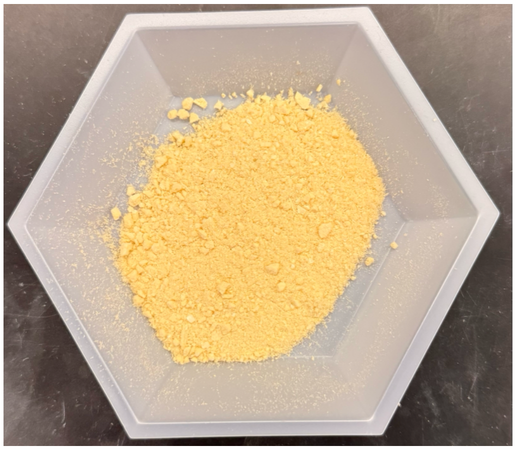

**Figure S4.** Lyophilized powder (~500 mg) from 300 mL TB medium.

A single colony from $LB_{kan}$ agar plate was picked using a sterile toothpick and cultured in $LB_{kan}$ medium (25 mL) at 37 °C and 230 rpm overnight. This preculture was used to inoculate 300 mL of $TB_{kan}$ medium (v/v = 3.0%) in a 1 L Erlenmeyer flask, and the expression culture was incubated at 37 °C and 200 rpm for ca. 3 h until the $OD_{600}$ reached ca. 2.0. The culture was cooled on ice for 20 min and induced with 0.5 mM isopropyl-$\beta$-D-thiogalatopyranoside (IPTG) (final concentration). Gene expression was conducted at 20 °C and 200 rpm for 20 h. *E. coli* cells were harvested by centrifugation at 4 °C and 6,000 g for 10 min using a Thermo Scientific Sorvall Lynx 6000 superspeed centrifuge. The cell pellet was suspended in Tris buffer (25 mL, 25 mM, pH = 9.0), followed by the addition of a PLP stock solution (10 mM in 25 mM Tris buffer, pH = 9.0) to a final PLP concentration of 0.2 mM. The cell suspension was transferred to a 120 mL stainless steel beaker and lysed by sonication using a Qsonica Q500 sonicator equipped with a standard probe (tip diameter = ½’’). Cell lysis conditions: 45% amplitude, 2 secs on, 4 secs off, 36 min in total (sonication time: 12 min). To pellet the cell debris, lysates were centrifuged using a Lynx 6000 superspeed centrifuge (15,000 g, 60 min, 4 °C). The corresponding supernatant was flash frozen with liquid nitrogen and lyophilized at 0.02 mTorr at –85 °C with a Labconco FreeZone Benchtop Freeze Dryer for 8 h. The resulting lyophilized powder was stored in –20 °C freezer until further use.

#### Enzyme concentration determination by SDS-PAGE analysis

The SDS-PAGE analysis was performed using a Bio-Rad Mini-PROTEAN Tetra Cell polyacrylamide electrophoresis system powered by a Bio-Rad Power Pac Basic power supply. The lyophilized powder was dissolved in Tris buffer (200 mM, pH = 9.0) to a concentration of 1.0 mg/mL and used for SDS-PAGE analysis. A stock solution of purified $\textit{Tm}\text{TA}^{\text{Het}}$ (*Tm*TA W86A V29G H125I, 41 mg/mL in KPi buffer) was diluted to a series of concentrations (1, 3, 5, 10, 20, 30 nmol/mL) with Tris buffer (200 mM, pH = 9.0) to serve as the standard solution for SDS-PAGE analysis. The lyophilized powder samples or purified $\textit{Tm}\text{TA}^{\text{Het}}$ standards (30 µL) were mixed with 10 µL 4× Laemmli buffer purchased from Bio-Rad, incubated at 95 °C for 10 min using a Bio-Rad T100 thermal cycler and then cooled down to room temperature. *(Note: incubation in a thermal cycler with a heated lid was found to be essential for excellent reproducibility. Incubation in a thermal mixer without a heated lid will lead to water condensation on PCR tube caps, resulting in a change of protein concentration and inaccurate determination of protein concentration.*)

Denatured protein samples were loaded into the wells of a Bio-Rad Mini-PROTEAN TGX Stain-Free gel (10 µL per well). 3.0 µL Pre-Stained Protein Marker II (10–200 kDa) from AmeriDx (catalog number: AG2058) was used as the protein ladder in electrophoresis, and the voltage on the electrophoresis power supply was set to 80 V for 20 min, then increased to 150 V for an additional 30 min. Upon the completion of electrophoresis, the SDS-PAGE gel was thoroughly rinsed with water, and stained with Coomassie blue by gently microwaving the gel in Bio-Rad Coomassie Brilliant Blue (R-250 Staining Solution purchased from Bio-Rad, catalog number: 1610436) for 40 s. The resulting mixture was then stained on a microplate shaker (200 rpm) for 3 min. The gel was subsequently destained in a destaining solution (AcOH/MeOH/dd $H_2O$ = 1:2:7, 100 mL) on a microplate shaker (200 rpm) for 2 h. The destaining solution was then replaced with a fresh destaining solution (AcOH/MeOH/dd $H_2O$ = 1:2:7, 100 mL) and destaining was continued on a microplate shaker overnight. The gel image (**Figure S5)** was acquired using a Bio-Rad Gel Doc EZ Imager, and the protein bands were analyzed by the Bio-Rad Gel Doc™ EZ System. A calibration curve (**Figure S6**) was developed from the purified $\textit{Tm}\text{TA}^{\text{Het}}$ standard series with varying concentrations on the same gel to determine the concentrations of lyophilized powder. The enzyme concentration of the lyophilized cell-free lysate powder is determined to be (3.09 ± 0.06) nmol/mg.

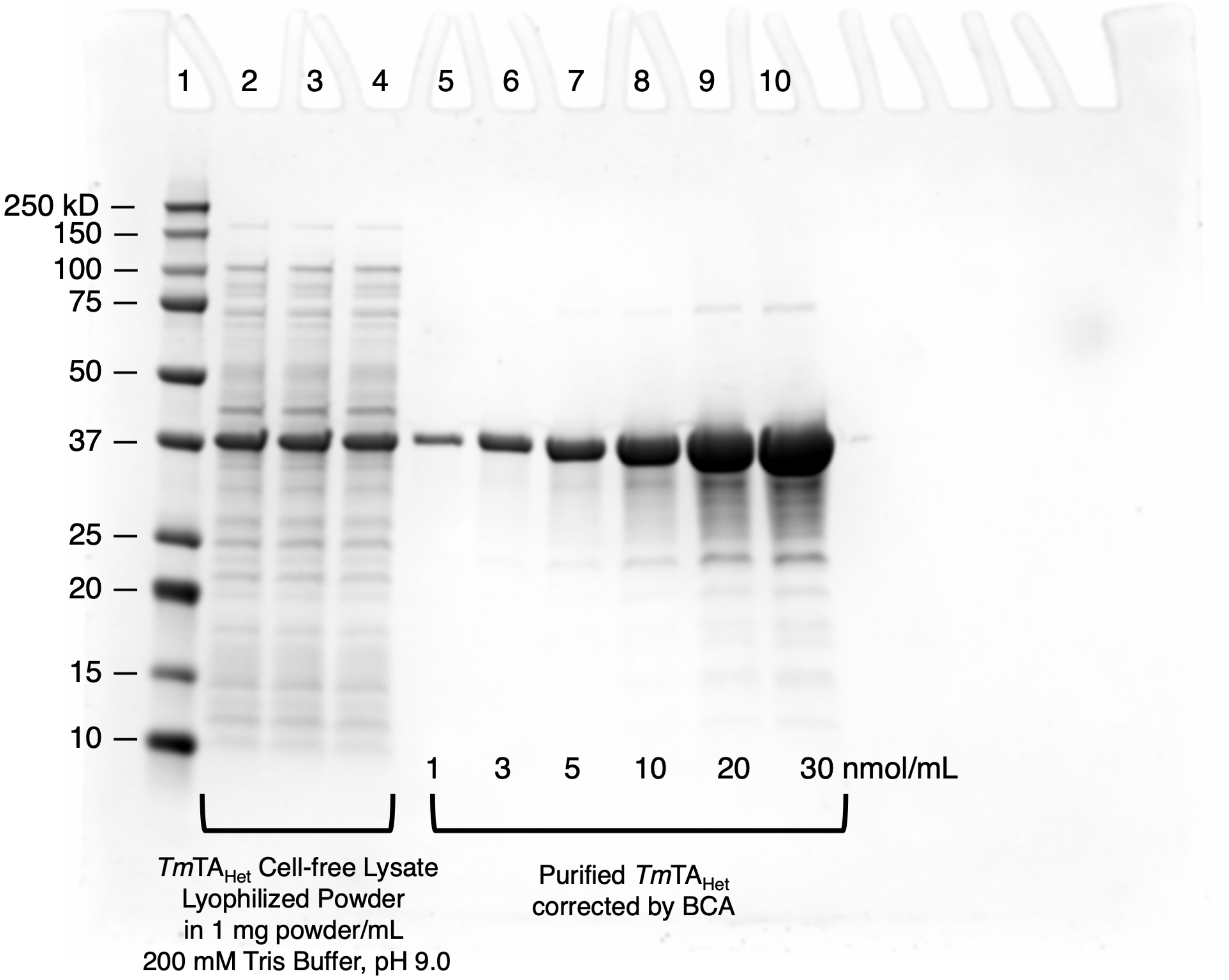


**Figure S5.** SDS-PAGE analysis for the concentration determination of lyophilized cell-free lysate powder of $\textit{Tm}TA^{Het}$

Lane 1: protein ladder

Lanes 2 – 4: 1.0 mg/mL lyophilized cell-free lysate powder of $\textit{Tm}TA^{Het}$ in Tris buffer (200mM, pH 9.0)

Lanes 5 – 10: purified $\textit{Tm}TA^{Het}$ Standard (concentration normalized by Pierce BCA assay)

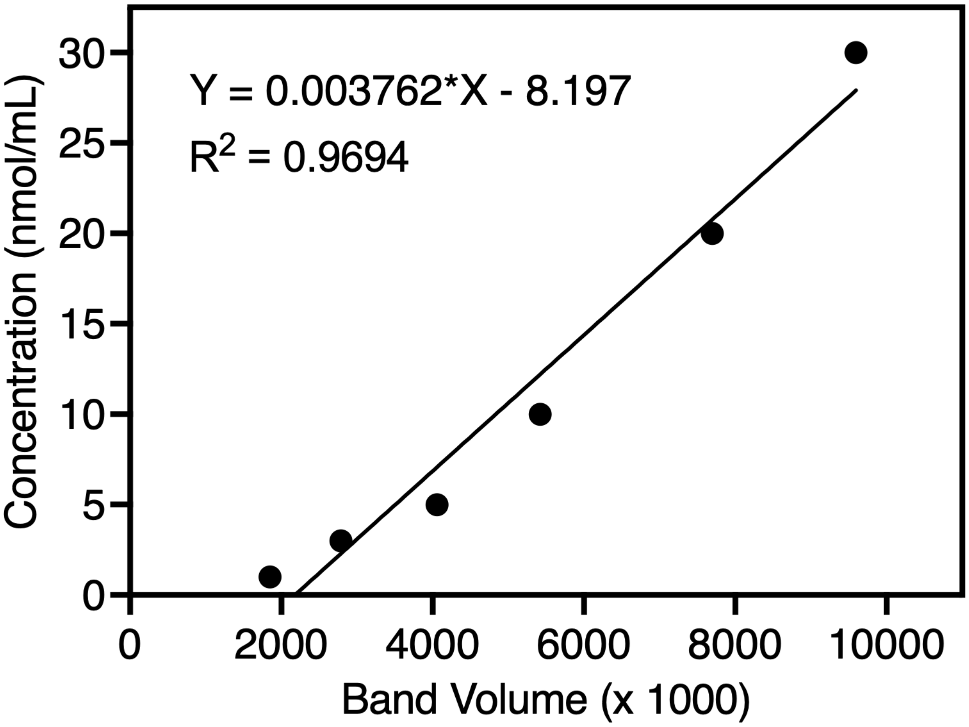


**Figure S6.** Calibration curve for the total enzyme concentration determination of lyophilized cell-free lysate powder of *Tm*$TA^{Het}$

### IV. Directed evolution of *Tm*TA$^{Het}$ variants

#### Evolutionary trajectory of *Tm*TA$^{Het}$

Prior to mutagenesis, molecular docking simulations were conducted using AutoDock5 to identify active-site residues in proximity to the product and PLP intermediates. Additionally, analysis of the crystal structure of *Tm*TA (PDB: 1LW5) using CAVER enabled visualization of the substrate access tunnel (teal mesh in **Figure S7**). Residues lining the tunnel and within the active site were selected for site-saturation mutagenesis (SSM) and screening to identify beneficial mutations.

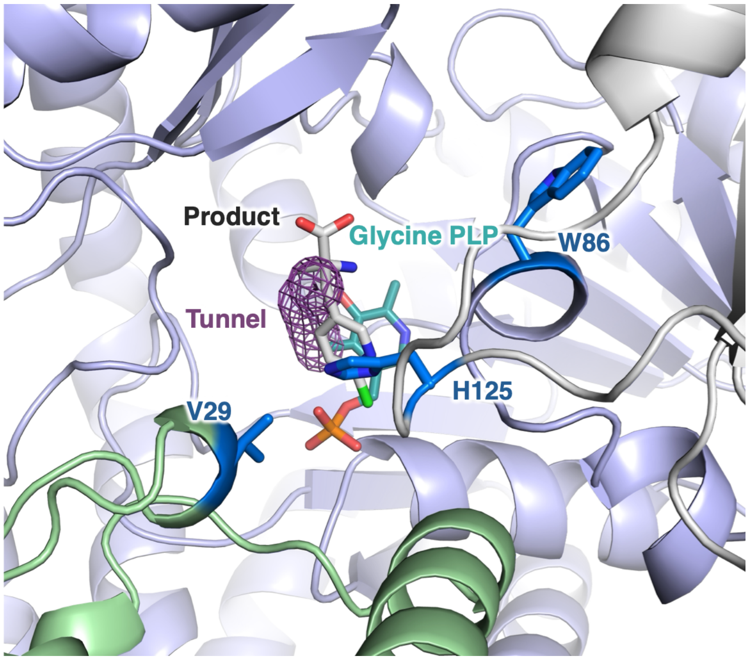


**Figure S7.** Docking model and substrate tunnel for *Tm*TA and (*S*)-**3a**.

**Table S1.** Summary of directed evolution of *Tm*$TA^{Het}$ (*Tm*TA W86A V29G H125I)

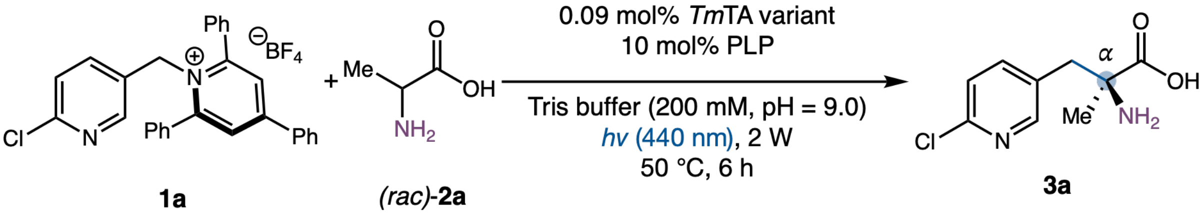


| parent | sites targeted by SSM | selection criterion | beneficial mutation |
| --- | --- | --- | --- |
| wt *Tm*TA | V29X, H83X, I84X, W86X | activity | W86A |
| *Tm*TA W86A | V29X, I84X, E88X, K224X | activity | V29G |
| *Tm*TA W86A V29G | Y30X, I84X, Y87X, E88X, P121X, H125X, K224X, N308X | activity | H125I |

**Table S2**. Primers used for site-saturation mutagenesis using the 22-c trick method for directed evolution of *Tm*$TA^{Het}$ (*Tm*TA W86A V29G H125I**)**

| DNA template | Primer name | Primer sequence |
| --- | --- | --- |
| wt *Tm*TA | V29X_fwd_NDT | CAGGCCGAAGTTGGCGATGAT**NDT**TATGGCGAAG |
| | V29X_fwd_VHG | CAGGCCGAAGTTGGCGATGAT**VHG**TATGGCGAAG |
| | V29X_fwd_TGG | CAGGCCGAAGTTGGCGATGAT**TGG**TATGGCGAAG |
| | V29X_rev | CATCGCCAACTTCGGCCTGAG |
| wt *Tm*TA | H83X_fwd_NDT | GAAGTTATTCTGGAAGCAGATAGT**NDT**ATTTTCTGGTATGAAG |
| | H83X_fwd_VHG | GAAGTTATTCTGGAAGCAGATAGT**VHG**ATTTTCTGGTATGAAG |
| | H83X_fwd_TGG | GAAGTTATTCTGGAAGCAGATAGT**TGG**ATTTTCTGGTATGAAG |
| | H83X_rev | ACTATCTGCTTCCAGAATAACTTCGTCAC |
| wt *Tm*TA | I84X_fwd_NDT | TTCTGGAAGCAGATAGTCAT**NDT**TTCTGGTATGAAGTTG |
| | I84X_fwd_VHG | TTCTGGAAGCAGATAGTCAT**VHG**TTCTGGTATGAAGTTG |
| | I84X_fwd_TGG | TTCTGGAAGCAGATAGTCAT**TGG**TTCTGGTATGAAGTTG |
| | I84X_rev | GACTATCTGCTTCCAGAATAACTTCGTC |
| wt *Tm*TA | W86X_fwd_NDT | CTGGAAGCAGATAGTCATATTTTC**NDT**TATGAAGTTGG |
| | W86X_fwd_VHG | CTGGAAGCAGATAGTCATATTTTC**VHG**TATGAAGTTGG |
| | W86X_fwd_TGG | CTGGAAGCAGATAGTCATATTTTC**TGG**TATGAAGTTGG |
| | W86X_rev | GAAAATATGACTATCTGCTTCCAGAATAACTTCG |
| *Tm*TA W86A | V29X_fwd_NDT | CAGGCCGAAGTTGGCGATGAT**NDT**TATGGCGAAG |
| | V29X_fwd_VHG | CAGGCCGAAGTTGGCGATGAT**VHG**TATGGCGAAG |
| | V29X_fwd_TGG | CAGGCCGAAGTTGGCGATGAT**TGG**TATGGCGAAG |
| | V29X_rev | CATCGCCAACTTCGGCCTGAG |
| *Tm*TA W86A | I84X_fwd_NDT | TTCTGGAAGCAGATAGTCAT**NDT**TTCGCGTATGAAGTT |
| | I84X_fwd_VHG | TTCTGGAAGCAGATAGTCAT**VHG**TTCGCGTATGAAGTT |
| | I84X_fwd_TGG | TTCTGGAAGCAGATAGTCAT**TGG**TTCGCGTATGAAGTT |
| | I84X_rev | ATGACTATCTGCTTCCAGAATAACTTCG |
| *Tm*TA W86A | E88X_fwd_NDT | TAGTCATATTTTCGCGTAT**NDT**GTTGGTGCAATGGCT |
| | E88X_fwd_VHG | TAGTCATATTTTCGCGTAT**VHG**GTTGGTGCAATGGCT |
| | E88X_fwd_TGG | TAGTCATATTTTCGCGTAT**TGG**GTTGGTGCAATGGCT |

| | | |
|---|---|---|
| | E88X_rev | ATACGCGAAAATATGACTATCTGCTTC |
| *Tm*TA W86A | K224X_fwd_NDT | CGTGCACGTAAAGCACGT**NDT**ATGCTGGGTG |
| | K224X_fwd_VHG | CGTGCACGTAAAGCACGT**VHG**ATGCTGGGTG |
| | K224X_fwd_TGG | CGTGCACGTAAAGCACGT**TGG**ATGCTGGGTG |
| | K224X_rev | ACGTGCTTTACGTGCACGTTCAATAAAA |
| *Tm*TA W86A V29G | Y30X_fwd_NDT | CGAAGTTGGCGATGATGGT**NDT**GGCGAAGATC |
| | Y30X_fwd_VHG | CGAAGTTGGCGATGATGGT**VHG**GGCGAAGATC |
| | Y30X_fwd_TGG | CGAAGTTGGCGATGATGGT**TGG**GGCGAAGATC |
| | Y30X_rev | ACCATCATCGCCAACTTCGGCCTGA |
| *Tm*TA W86A V29G | I84X_fwd_NDT | TTCTGGAAGCAGATAGTCAT**NDT**TTCGCGTATGAAGTT |
| | I84X_fwd_VHG | TTCTGGAAGCAGATAGTCAT**VHG**TTCGCGTATGAAGTT |
| | I84X_fwd_TGG | TTCTGGAAGCAGATAGTCAT**TGG**TTCGCGTATGAAGTT |
| | I84X_rev | ATGACTATCTGCTTCCAGAATAACTTCG |
| *Tm*TA W86A V29G | Y87X_fwd_NDT | GAAGCAGATAGTCATATTTTCGCG**NDT**GAAGTTGGTGC |
| | Y87X_fwd_VHG | GAAGCAGATAGTCATATTTTCGCG**VHG**GAAGTTGGTGC |
| | Y87X_fwd_TGG | GAAGCAGATAGTCATATTTTCGCG**TGG**GAAGTTGGTGC |
| | Y87X_rev | CGCGAAAATATGACTATCTGCTTCC |
| *Tm*TA W86A V29G | E88X_fwd_NDT | TAGTCATATTTTCGCGTAT**NDT**GTTGGTGCAATGGCT |
| | E88X_fwd_VHG | TAGTCATATTTTCGCGTAT**VHG**GTTGGTGCAATGGCT |
| | E88X_fwd_TGG | TAGTCATATTTTCGCGTAT**TGG**GTTGGTGCAATGGCT |
| | E88X_rev | ATACGCGAAAATATGACTATCTGCTTC |
| *Tm*TA W86A V29G | P121X_fwd_NDT | CTGATGATGTTCGTAAAGCAATTCGT**NDT**CGTAATATTC |
| | P121X_fwd_VHG | CTGATGATGTTCGTAAAGCAATTCGT**VHG**CGTAATATTC |
| | P121X_fwd_TGG | CTGATGATGTTCGTAAAGCAATTCGT**TGG**CGTAATATTC |
| | P121X_rev | ACGAATTGCTTTACGAACATCATCAGGG |
| *Tm*TA W86A V29G | H125X_fwd_NDT | AAGCAATTCGTCCGCGTAATATT**NDT**TTTCCGCGTACC |
| | H125X_fwd_VHG | AAGCAATTCGTCCGCGTAATATT**VHG**TTTCCGCGTACC |
| | H125X_fwd_TGG | AAGCAATTCGTCCGCGTAATATT**TGG**TTTCCGCGTACC |
| | H125X_rev | AATATTACGCGGACGAATTGCTTTACGAACATCATCAGG |
| *Tm*TA W86A V29G | K224X_fwd_NDT | CGTGCACGTAAAGCACGT**NDT**ATGCTGGGTG |
| | K224X_fwd_VHG | CGTGCACGTAAAGCACGT**VHG**ATGCTGGGTG |
| | K224X_fwd_TGG | CGTGCACGTAAAGCACGT**TGG**ATGCTGGGTG |

| | | |
|---|---|---|
| | K224X_rev | ACGTGCTTTACGTGCACGTTCAATAAAA |
| *Tm*TA<br>W86A<br>V29G | N308X_fwd_NDT | GCAATAGTGGCGTGCTGGCA**NDT**GCCGTTAGCGAT |
| | N308X_fwd_VHG | GCAATAGTGGCGTGCTGGCA**VHG**GCCGTTAGCGAT |
| | N308X_fwd_TGG | GCAATAGTGGCGTGCTGGCA**TGG**GCCGTTAGCGAT |
| | N308X_rev | TGCCAGCACGCCACTATTGCGCAGT |

**Table S3**. Enzyme activity and selectivity summary for photobiocatalytic synthesis of **3a**[a]

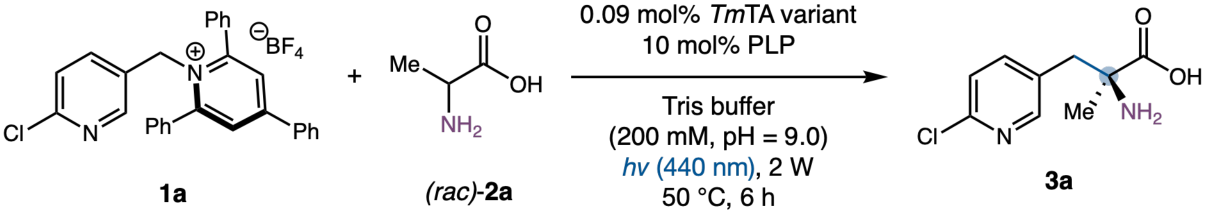


| entry | *Tm*TA variant | yield of **3a** | e.r. of **3a** |
| --- | --- | --- | --- |
| 1 | wt *Tm*TA | (6 ± 0)% | >99:1 |
| 2 | *Tm*TA W86A | (21 ± 1)% | >99:1 |
| 3 | *Tm*TA W86A V29G | (90 ± 2)% | >99:1 |
| 4 | *Tm*TA W86A V29G H125I ($\textit{Tm}\text{TA}^{\text{Het}}$) | (95 ± 3)% | >99:1 |

[a] **1a** (3.0 mM), (*rac*)-**2 (**30 mM), 0.09 mol% $\textit{Tm}\text{TA}^{\text{Het}}$ (2.7 μM), PLP (0.3 mM), $h\nu$ (440 nm, 2.0 W), 200 mM Tris buffer (pH = 9.0), DMSO (3.0% v/v), 50 °C, 6.0 h.

### V. Selected further results for reaction development

**Table S4.** Buffer evaluation for biocatalytic enantioselective synthesis of **3a**[a]

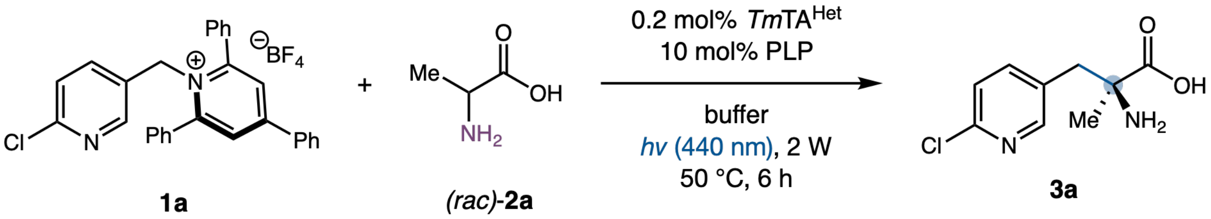



| entry | buffer | yield of **3a** | e.r. of **3a** |
| --- | --- | --- | --- |
| 1 | Ches (100 mM, pH 9.0) | (92 ± 2)% | >99:1 |
| 2 | Ches (100 mM, pH 9.5) | (89 ± 2)% | >99:1 |
| 3 | Ches (200 mM, pH 9.0) | (84 ± 2)% | >99:1 |
| 4 | Tris (200 mM, pH 7.5) | (67 ± 6)% | >99:1 |
| 5 | Tris (200 mM, pH 8.0) | (90 ± 4)% | >99:1 |
| 6 | Tris (200 mM, pH 8.5) | (93 ± 1)% | >99:1 |
| 7 | Tris (200 mM, pH 9.0) | (96 ± 2)% | >99:1 |
| 8 | HEPES (200 mM, pH 8.0) | (60 ± 2)% | >99:1 |
| 9 | MOPS (200 mM, pH 8.0) | (60 ± 7)% | >99:1 |

[a] **1a** (3.0 mM), (*rac*)-**2** **(**30 mM), 0.2 mol% $\mathit{Tm}\mathrm{TA}^{\mathrm{Het}}$ (6.0 μM), PLP (0.3 mM), $h\nu$ (440 nm, 2.0 W), buffer, DMSO (3.0% v/v), 50 °C, 6.0 h.

**Table S5.** Effect of PLP and (*rac*)-**2** loading for enantioselective synthesis of **3a**[a]

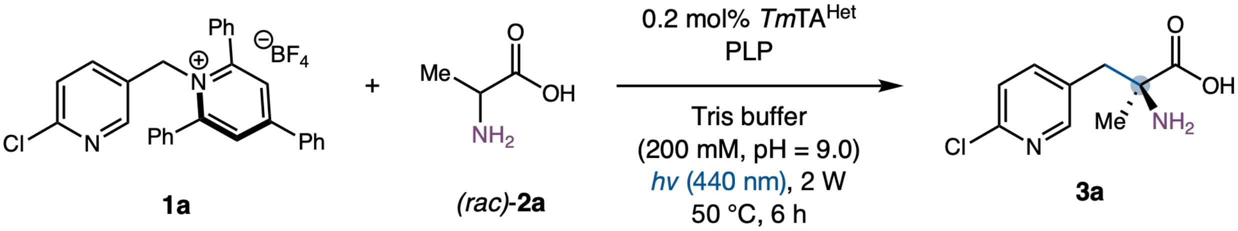


| entry | PLP loading | (*rac*)-**2** loading | yield of **3a** | e.r. of **3a** |
| --- | --- | --- | --- | --- |
| 1 | 5 mol% | 5 eq. | (99 ± 1)% | >99:1 |
| 2 | 2 mol% | 5 eq. | (95 ± 3)% | >99:1 |
| 3 | 2 mol% | 2 eq. | (88 ± 2)% | >99:1 |
| 4 | 1 mol% | 5 eq. | (90 ± 3)% | >99:1 |
| 5 | 1 mol% | 2 eq. | (83 ± 6)% | >99:1 |
| 6 | 1 mol% | 1 eq. | (54 ± 2)% | >99:1 |
| 7 | 0 mol% | 5 eq. | (65 ± 6)% | >99:1 |

[a] **1a** (3.0 mM), (*rac*)-**2**, 0.2 mol% *Tm*$TA^{Het}$ (6.0 μM), PLP, $h\nu$ (440 nm, 2.0 W), 200 mM Tris buffer (pH = 9.0), DMSO (3.0% v/v), 50 °C, 6.0 h.

**Table S6.** Reaction time of D-**2** and L-**2** evaluation of photobiocatalytic synthesis of **3a**[a]

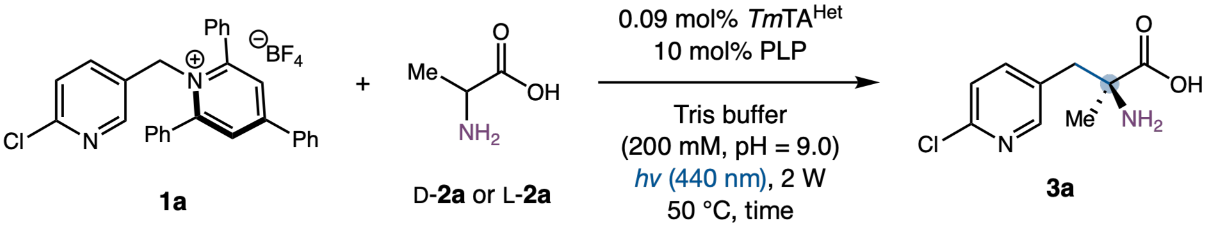


| entry | substrate | reaction time | yield of **3a** | e.r. of **3a** |
| --- | --- | --- | --- | --- |
| 1 | L-**2** | 30 min | (3 ± 0.2)% | >99:1 |
| 2 | L-**2** | 1.0 h | (6 ± 0.3)% | >99:1 |
| 3 | L-**2** | 2.0 h | (9 ± 0.4)% | >99:1 |
| 4 | L-**2** | 4.0 h | (11 ± 0.6)% | >99:1 |
| 5 | L-**2** | 6.0 h | (11 ± 0.7)% | >99:1 |
| 6 | D-**2** | 30 min | (54 ± 2)% | >99:1 |
| 7 | D-**2** | 1.0 h | (79 ± 9)% | >99:1 |
| 8 | D-**2** | 2.0 h | (92 ± 4)% | >99:1 |
| 9 | D-**2** | 4.0 h | (95 ± 5)% | >99:1 |
| 10 | D-**2** | 6.0 h | (95 ± 3)% | >99:1 |

[a] **1a** (3.0 mM), L- or D-**2** (15 mM), 0.09 mol% $\textit{Tm}TA^{Het}$ (2.7 μM), PLP (0.3 mM), $h\nu$ (440 nm, 2.0 W), 200 mM Tris buffer (pH = 9.0), DMSO (3.0% v/v), 50 °C, 6.0 h.

**Table S7.** Turnover efficiency of photobiocatalytic enantioselective synthesis of **3a**[a]

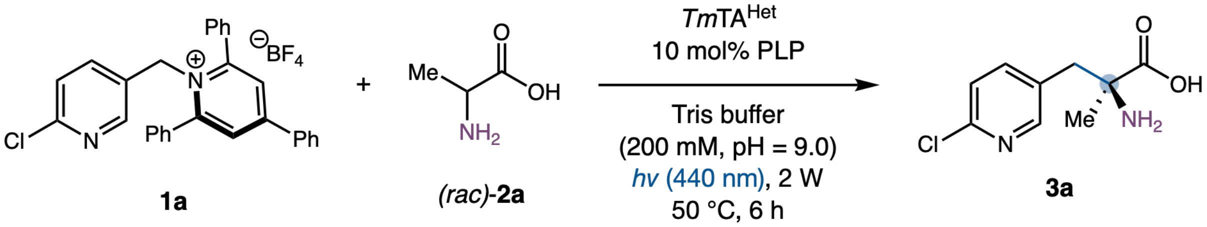


| entry | enzyme loading | yield of **3a** | e.r. of **3a** | TTN |
| --- | --- | --- | --- | --- |
| 1 | 0.09 mol% | (95 ± 3)% | >99:1 | 1060 |
| 2 | 0.05 mol% | (73 ± 5)% | >99:1 | 1460 |
| 3 | 0.04 mol% | (45 ± 3)% | >99:1 | 1125 |
| 4 | 0.03 mol% | (29 ± 6)% | >99:1 | 970 |
| 5 | 0.02 mol% | (20 ± 0)% | >99:1 | 1000 |
| 6 | 0.01 mol% | (8 ± 0)% | >99:1 | 800 |
| 7 | 0.009 mol% | (7 ± 0)% | >99:1 | 778 |

[a] **1a** (3.0 mM), (*rac*)-**2** (30 mM), x mol% $\mathit{Tm}\mathrm{TA}^{\mathrm{Het}}$, PLP (0.3 mM), $h\nu$ (440 nm, 2.0 W), 200 mM Tris buffer (pH = 9.0), DMSO (3.0% v/v), 50 °C, 6.0 h.

**Table S8.** Alanine racemization control experiment[a]

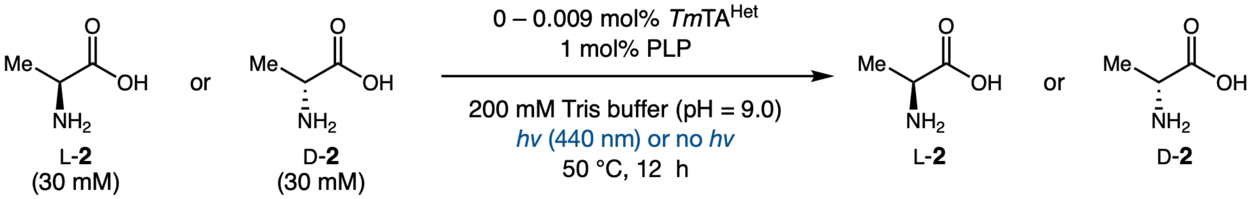


| Entry | Alanine (30 mM) | *Tm*$TA^{Het}$ loading | hv (440 nm) | Enantiomeric ratio (%) |
| --- | --- | --- | --- | --- |
| 1 | L-**2** | *Tm*$TA^{Het}$ (0.009 mol%) | 440 nm | >99 : 1 |
| 2 | D-**2** | *Tm*$TA^{Het}$ (0.009 mol%) | 440 nm | 4.5 : 95.5 |
| 3 | L-**2** | – | 440 nm | >99 : 1 |
| 4 | D-**2** | – | 440 nm | 4.5 : 95.5 |
| 5 | L-**2** | *Tm*$TA^{Het}$ (0.009 mol%) | – | >99 : 1 |
| 6 | D-**2** | *Tm*$TA^{Het}$ (0.009 mol%) | – | 4.5 : 95.5 |
| 7 | L-**2** | – | – | >99 : 1 |
| 8 | D-**2** | – | – | 4.5 : 95.5 |

[a]**L-** or **D-2 (**30 mM), *Tm*$TA^{Het}$ (2.7 μM or none), PLP (0.3 mM), $h\nu$ (440 nm, 2.0 W) or dark, 200 mM Tris buffer (pH = 9.0), DMSO (3.0% v/v), 50 °C, 12 h. Enantiomeric ratio were determined by Marfey’s derivatization.[3]

**Experimental Procedure.** To a 1.5 mL Eppendorf tube were added 5 μL of the reaction mixture as described above, 45 μL 200 mM Tris buffer (pH = 9.0), 1 M aq. $NaHCO_3$ (100 μL), DMSO (50 μL) and a stock solution of Marfey’s reagent, namely (*S*)-1-fluoro2-4-dinitrophenyl-5-L-alanine amide ((*S*)-FDAA) or (*R*)-1-fluoro-2-4-dinitrophenyl-5-L-alanine amide ((R)-FDAA) (50 μL, 20 mM in acetone). The vial was then placed in a microplate shaker and shaken at room temperature and 800 rpm for 12 h. The reaction mixture was diluted with 1:1 $CH_3CN$ /1 M aq. HCl (800 μL) to afford a clear solution and analyzed by LC-MS.

A representative LC-MS analysis method is as follows: Kromasil 100-5-C18 column (4.6 × 50 mm, 5 μm), flow rate = 1.0 mL/min, from 5% $CH_3CN$ (0.1% formic acid) in $H_2O$ (0.1% v/v formic acid) ramp up to 40% $CH_3CN$ (0.1% formic acid) in $H_2O$ (0.1% formic acid) over the course of 30.0 min, then ramp up to 95% $CH_3CN$ (0.1% formic acid) in $H_2O$ (0.1% formic acid) over the course of 1.0 min, hold at 95% $CH_3CN$ (0.1% formic acid) in $H_2O$ (0.1% formic acid) for 2.0 min.

### VI. UV-Visible Spectroscopy Analysis, Emission, Excitation Spectrum and Time-Correlated Single-Photon Counting Experiment

#### UV-visible spectroscopy analysis

UV-Vis spectra (300–600 nm) were recorded on a Shimadzu UV1800 spectrophotometer using a quartz cuvette. In this UV-Vis spectroscopic analysis, 4 µL *Tm*$TA^{Het}$ (30 mg/mL in KPi buffer, pH= 8.0) in 200 mM KPi buffer (196 µL) was used (final *Tm*$TA^{Het}$ concentration: 15 µM in 200 µL KPi buffer, pH = 9.0). To evaluate the air stability of the resulting species, the quinonoid intermediate was generated using *Tm*$TA^{Het}$ or *Tm*TA E88T and incubated with D-**2** or L-**2**. An initial UV-visible spectrum ($t = 0$) was recorded without exposure to air. The sample was then exposed to air, and subsequent spectra were recorded every 5 min up to 25 min (**Figure S8**). The quinonoid species derived from *Tm*TA E88T showed a first-order decay upon the exposure to the air (**Figure S9**).

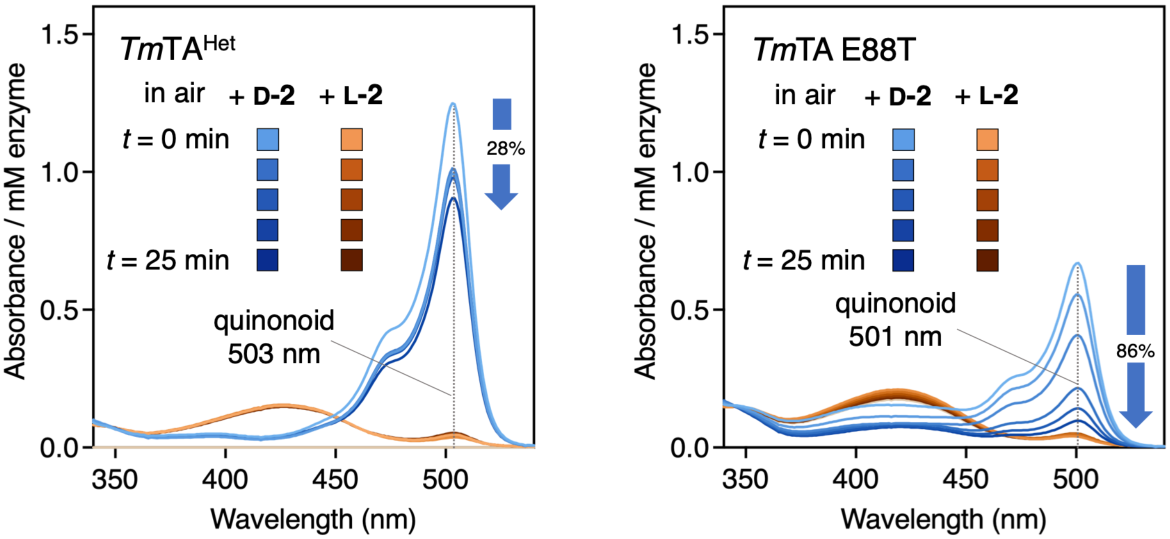


**Figure S8.** Comparison of the UV-visible spectra of *Tm*$TA^{Het}$ and *Tm*TA E88T

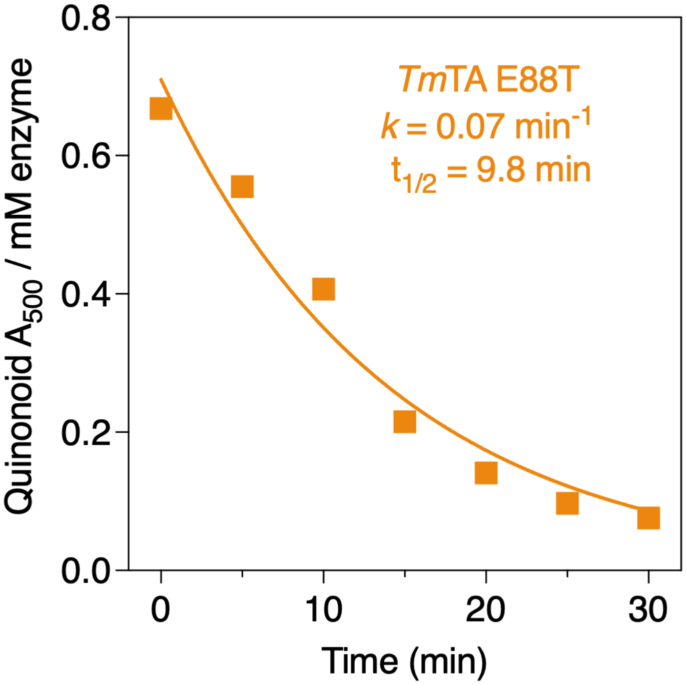


**Figure S9.** First-order decay kinetics of quinonoid species derived from *Tm*TA E88T

#### Photoluminescence emission and excitation spectroscopy analysis

Photoluminescence emission and excitation spectra were recorded on a PTI QuantaMaster steady-state fluorometer using a 1 cm × 1 cm quartz fluorescence cuvette fitted with a J. Young valve (**Figure S10**). The 200 mM Tris buffer (pH = 9.0) was degassed through five-cycle of freeze-pump-thaw to remove soluble gas in the solution. In a Coy anaerobic chamber, the following stock solutions were prepared: D-alanine (0.5 M in degassed 200 mM Tris buffer, pH = 9.0). To a 1-dram vial were added 200 mM Tris buffer (2860 µL, pH = 9.0), 80 µL *Tm*TA$^{Het}$ enzyme solution (ca. 30 mg/mL), and 60 µL D-alanine stock solution sequentially (final *Tm*TA concentration: 20 µM; final D-alanine concentration: 2 mM in 3000 µL 200 mM Tris buffer, pH = 9.0).

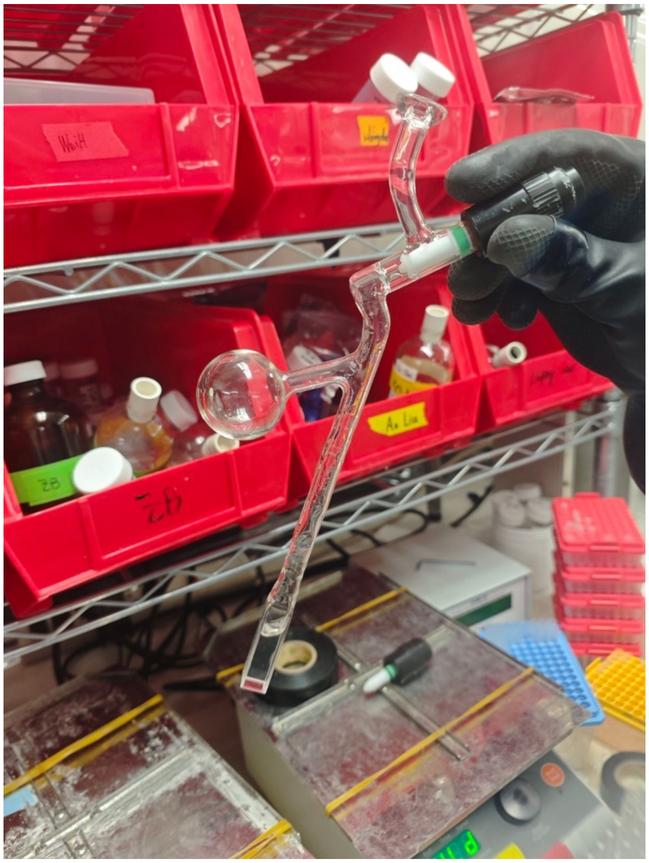


**Figure S10.** Quartz fluorescence cuvette fitted with a J. Young valve

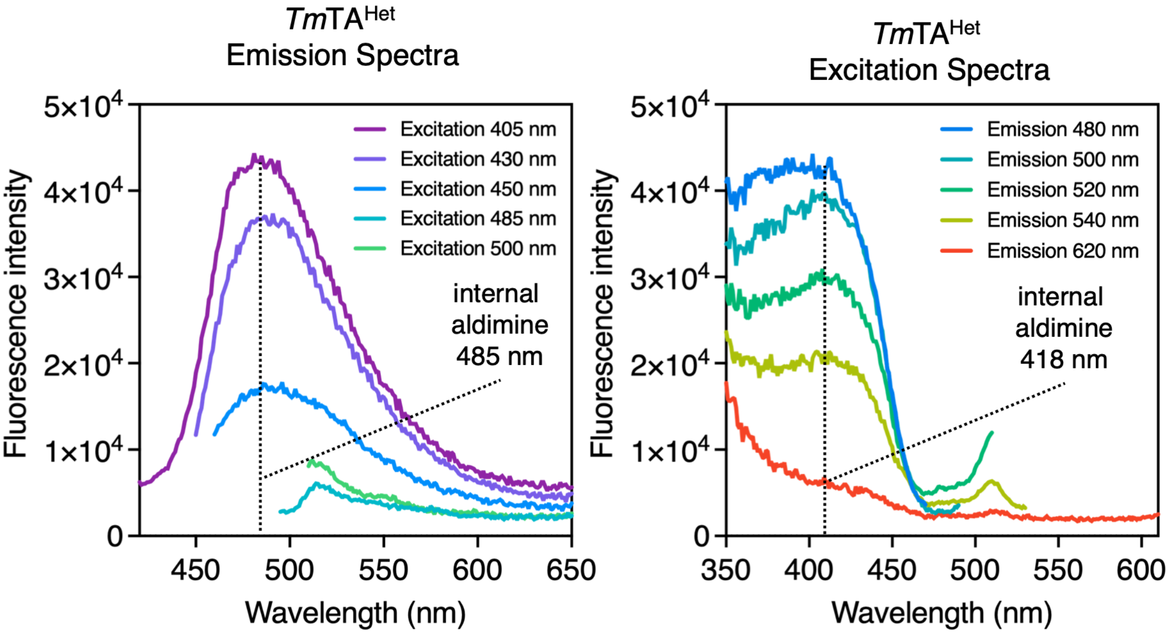

**Figure S11.** Photoluminescence emission and excitation spectroscopy of *Tm*$TA^{Het}$ (internal aldimine, no D-Ala).

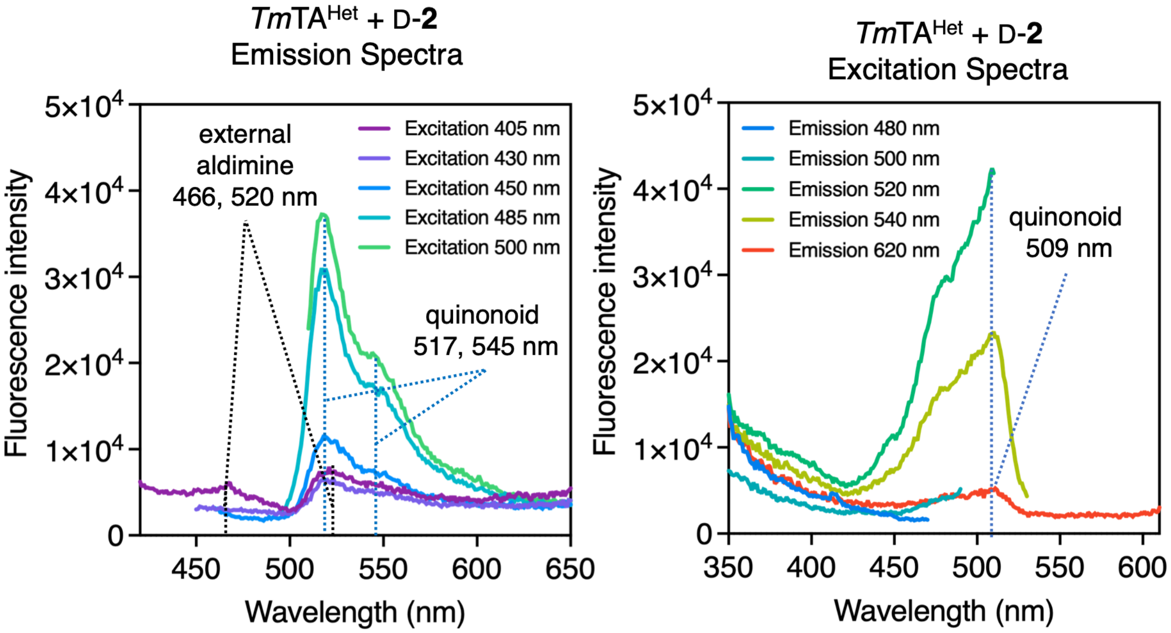


**Figure S12.** Photoluminescence emission and excitation spectroscopy of *Tm*$TA^{Het}$ in the presence of D-Ala (quinonoid).

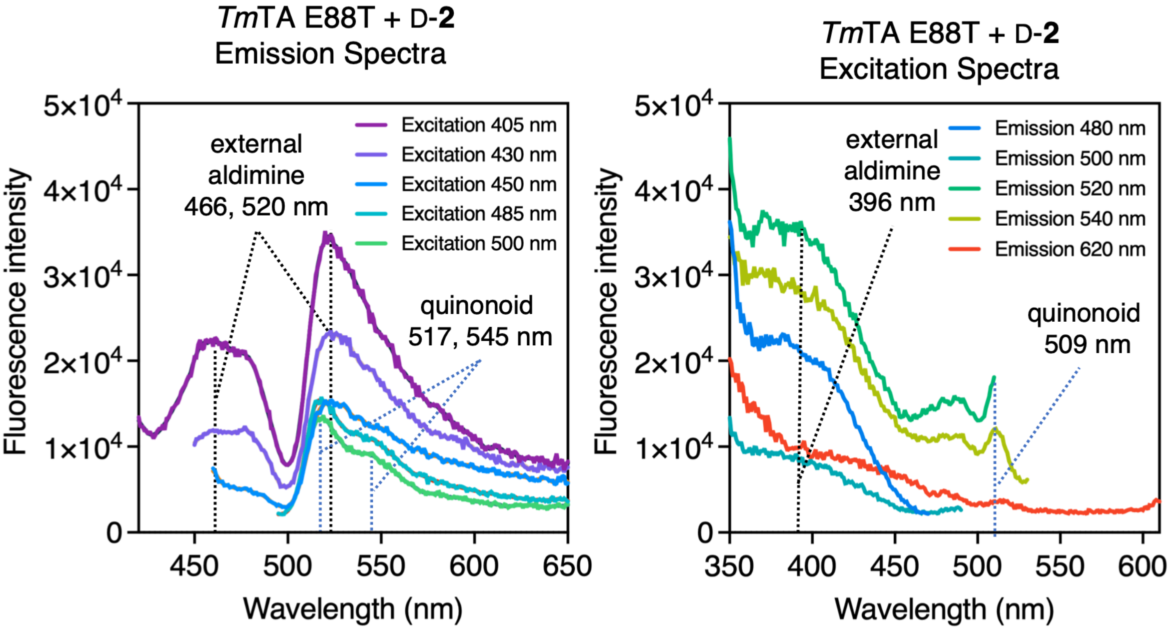

**Figure S13.** Photoluminescence emission and excitation spectroscopy of *Tm*TA E88T in the presence of D-Ala (quinonoid and external aldimine).

#### Time-correlated single-photon counting (TCSPC) experiment

All the *Tm*TA samples were prepared and sealed in a Coy anaerobic chamber under strictly anaerobic conditions. Buffer (200 mM Tris buffer, pH 9.0) was degassed by five freeze-pump-thaw cycles and transferred into the anaerobic chamber. The *Tm*TA stock solution (30 mg $mL^{-1}$ in 100 mM KPi, pH 8.0) was diluted into degassed buffer to a final concentration of 20 μM in a 1 cm × 1 cm quartz fluorescence cuvette fitted with a J. Young valve.

Quinonoid intermediates were generated *in situ* by addition of D-alanine (D-Ala) to a final concentration of 2 mM inside the anaerobic chamber. Two samples were measured, including: (a) 20 μM $\textit{Tm}TA^{Het}$ + 2 mM D-Ala, and (b) 20 μM *Tm*TA E88T + 2 mM D-Ala.

Fluorescence life-time measurements were performed using the Time-Correlated Single Photon Counting (TCSPC) technique.[4] Approximately 100 femtosecond (fs) excitation pulses with a wavelength of 488 nm were produced by focusing the output of fs Ti:Sapphire laser (Spectraphysics Tsunami) running at 900 nm into the MKS/Newport supercontinuum generation device (SCG-800) and using a 10 nm bandpass filter (Thorlabs FBH488-10) to select the desired wavelength range from the supercontinuum spectrum. Before the supercontinuum generation, the laser repetition rate was reduced to 2 MHz by a home-made acousto-optical pulse picker in order to avoid saturation of the chromophore. TCSPC detection system is equipped with a single-photon counting avalanche photodiode module (Micro Photon Devices) and a photon correlator unit (PicoQuant PicoHarp 300) and has an instrument response time less than 30 picoseconds in the visible range of the spectrum (detector limited). The triggering signal for the TCSPC device was generated by sending a small fraction of the laser beam onto a fast (400 MHz bandwidth) Si photodiode (Thorlabs Inc.). The fluorescence signal was collected in a 90-degree geometry and dispersed in an Acton Research SPC-500 monochromator after passing through a pump-blocking, long-wavelength-pass, autofluorescence-free, interference filter (Omega Filters, ALP series). The monochromator is equipped with a CCD camera (Roper Scientific PIXIS-400), allowing for monitoring of the fluorescence spectrum.

Emission decays were fitted to a sum of two exponentials, $I(t) = \Sigma_i \alpha_i \exp(-t/\tau_i) + b$, over the interval beginning 6 ps after the decay maximum so as to exclude the instrument-limited rising edge. Fitting was performed by Poisson maximum-likelihood estimation (GraphPad Prism 10), appropriate to the counting statistics of TCSPC, with the constant background term $b$ allowed to float. Fit quality was assessed from the dispersion parameter, the Durbin–Watson statistic, and the distribution of weighted residuals.

The wavelength at 488 nm selectively excited the quinonoid. The photoluminescence excitation spectrum of *Tm*$TA^{Het}$ + D-alanine monitored at $\lambda_{em}$ = 520 nm peaks at 509 nm and follows the quinonoid absorption band at 497–503 nm, while the internal aldimine ($\lambda_{max}$ = 418 nm) and the external aldimine ($\lambda_{max}$ = 396 nm) contribute negligibly at this excitation wavelength (Figure S10 and S12). The emission decay of the *Tm*$TA^{Het}$ quinonoid required two exponential components. The faster component (≈20 ps) lies below the 30 ps instrument response function (IRF) and is reported as an upper limit ($\tau_1$ < IRF) rather than as a resolved lifetime. The resolved component is $\tau_2$ = 0.205 ns (95% CI 0.201–0.209 ns). Measured under identical conditions, *Tm*TA E88T provides $\tau_2$ = 0.210 ns (95% CI 0.206–0.214 ns).

The two decays are indistinguishable within their confidence intervals, indicating that the excited-state photophysics of the quinonoid remains largely unchanged for the previously engineered *Tm*TA E88T variant and the newly engineered *Tm*$TA^{Het}$ variant. The difference between the two variants was preliminary determined to be the efficiency in their quinonoid formation. In the photoluminescence excitation (PLE) spectra recorded at $\lambda_{em}$ = 520 nm, *Tm*$TA^{Het}$ + D-alanine shows a dominant band at 509 nm corresponding to the quinonoid species, whereas the same band in *Tm*TA E88T is 2.2-fold weaker and the emission is dominated by external aldimine species excited at 396 nm (**Figure S12** and **S13**). We therefore attribute the superior performance of *Tm*$TA^{Het}$ to more efficient formation and accumulation of the quinonoid intermediate rather than to any change in its excited-state properties.

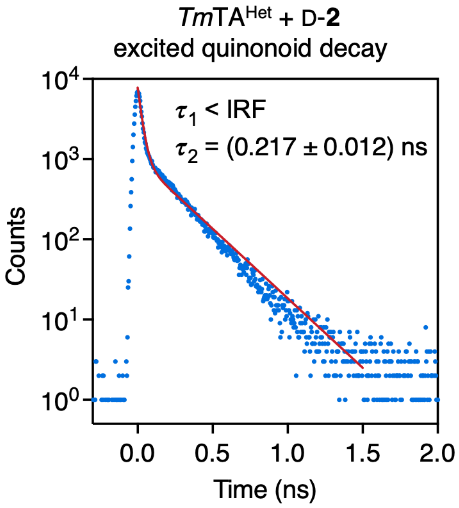


**Figure S14. Time-resolved luminescence of 20 μM TmTAHet** and 2 mM D-alanine in 200 mM Tris buffer, pH 9.0, $\lambda_{em}$ = 520 nm)

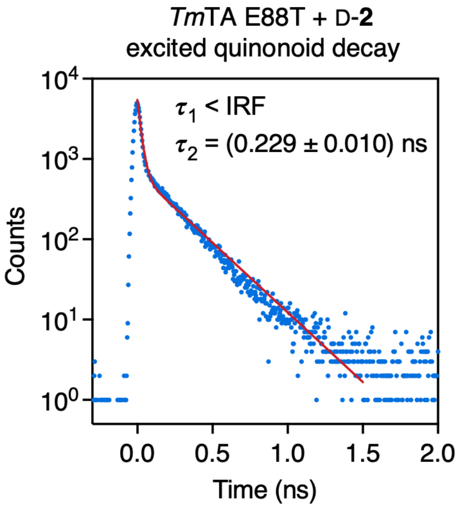


**Figure S15. Time-resolved luminescence of 20 μM TmTA E88T** and 2 mM D-alanine in 200 mM Tris buffer, pH 9.0, $\lambda_{em}$ = 520 nm)

### VII. DNA and protein sequences

#### Wild-type *Tm*TA

##### DNA sequence

ATGGGCAGCAGCCATCATCATCATCATCACAGCAGCGGCCTGGTGCCGCGCGGCAGCCATATGA
TCGATCTGCGCAGCGATACCGTGACCAAACCGACAGAAGAAATGCGTAAAGCAATGGCTCAGGC
CGAAGTTGGCGATGATGTTTATGGCGAAGATCCGACCATTAATGAACTGGAACGTCTGGCCGCC
GAAACCTTTGGTAAAGAAGCCGCCCTGTTTGTGCCGAGCGGTACAATGGGTAATCAGGTGAGCA
TTATGGCCCATACCCAGCGCGGTGACGAAGTTATTCTGGAAGCAGATAGTCATATTTTCTGGTA
TGAAGTTGGTGCAATGGCTGTTCTGAGCGGTGTGATGCCGCATCCTGTTCCTGGTAAAAATGGT
GCAATGGACCCTGATGATGTTCGTAAAGCAATTCGTCCGCGTAATATTCATTTTCCGCGTACCA
GTCTGATTGCAATTGAAAATACCCATAATCGTAGCGGTGGTCGCGTTGTTCCGCTGGAAAATAT
TAAGGAAATTTGTACCATCGCCAAAGAACATGGTATTAATGTGCATATTGACGGTGCCCGTATT
TTTAATGCAAGCATTGCAAGTGGTGTTCCGGTGAAAGAATATGCCGGTTATGCCGATAGTGTTA
TGTTTTGTCTGAGTAAAGGTCTGTGTGCCCCGGTTGGTAGCGTGGTTGTTGGTGACCGTGATTT
TATTGAACGTGCACGTAAAGCACGTAAAATGCTGGGTGGTGGTATGCGTCAGGCAGGTGTTCTG
GCAGCTGCAGGTATTATTGCACTGACCAAAATGGTGGATCGCCTGAAAGAAGATCATGAAAATG
CACGCTTTCTGGCACTGAAACTGAAAGAAATTGGCTATAGTGTTAACCCGGAAGATGTGAAAAC
CAATATGGTTATTCTGCGTACCGATAATCTGAAAGTTAATGCCCACGGTTTTATTGAAGCACTG
CGCAATAGTGGCGTGCTGGCAAATGCCGTTAGCGATACCGAAATTCGCCTGGTTACCCATAAAG
ATGTTAGTCGTAATGATATTGAGGAAGCCCTGAATATTTTTGAAAAACTGTTTCGTAAGTTCAG
CTAA

##### Protein sequence

MGSSHHHHHHSSGLVPRGSHMIDLRSDTVTKPTEEMRKAMAQAEVGDDVYGEDPTINELERLAA
ETFGKEAALFVPSGTMGNQVSIMAHTQRGDEVILEADSHIFWYEVGAMAVLSGVMPHPVPGKNG
AMDPDDVRKAIRPRNIHFPRTSLIAIENTHNRSGGRVVPLENIKEICTIAKEHGINVHIDGARI
FNASIASGVPVKEYAGYADSVMFCLSKGLCAPVGSVVVGDRDFIERARKARKMLGGGMRQAGVL
AAAGIIALTKMVDRLKEDHENARFLALKLKEIGYSVNPEDVKTNMVILRTDNLKVNAHGFIEAL
RNSGVLANAVSDTEIRLVTHKDVSRNDIEEALNIFEKLFRKFS

## *Tm*TA W86A

##### DNA sequence

ATGGGCAGCAGCCATCATCATCATCATCACAGCAGCGGCCTGGTGCCGCGCGGCAGCCATATGA
TCGATCTGCGCAGCGATACCGTGACCAAACCGACAGAAGAAATGCGTAAAGCAATGGCTCAGGC
CGAAGTTGGCGATGATGTTTATGGCGAAGATCCGACCATTAATGAACTGGAACGTCTGGCCGCC
GAAACCTTTGGTAAAGAAGCCGCCCTGTTTGTGCCGAGCGGTACAATGGGTAATCAGGTGAGCA
TTATGGCCCATACCCAGCGCGGTGACGAAGTTATTCTGGAAGCAGATAGTCATATTTTC**GCG**TA
TGAAGTTGGTGCAATGGCTGTTCTGAGCGGTGTGATGCCGCATCCTGTTCCTGGTAAAAATGGT
GCAATGGACCCTGATGATGTTCGTAAAGCAATTCGTCCGCGTAATATTCATTTTCCGCGTACCA
GTCTGATTGCAATTGAAAATACCCATAATCGTAGCGGTGGTCGCGTTGTTCCGCTGGAAAATAT
TAAGGAAATTTGTACCATCGCCAAAGAACATGGTATTAATGTGCATATTGACGGTGCCCGTATT
TTTAATGCAAGCATTGCAAGTGGTGTTCCGGTGAAAGAATATGCCGGTTATGCCGATAGTGTTA
TGTTTTGTCTGAGTAAAGGTCTGTGTGCCCCGGTTGGTAGCGTGGTTGTTGGTGACCGTGATTT
TATTGAACGTGCACGTAAAGCACGTAAAATGCTGGGTGGTGGTATGCGTCAGGCAGGTGTTCTG
GCAGCTGCAGGTATTATTGCACTGACCAAAATGGTGGATCGCCTGAAAGAAGATCATGAAAATG
CACGCTTTCTGGCACTGAAACTGAAAGAAATTGGCTATAGTGTTAACCCGGAAGATGTGAAAAC
CAATATGGTTATTCTGCGTACCGATAATCTGAAAGTTAATGCCCACGGTTTTATTGAAGCACTG
CGCAATAGTGGCGTGCTGGCAAATGCCGTTAGCGATACCGAAATTCGCCTGGTTACCCATAAAG
ATGTTAGTCGTAATGATATTGAGGAAGCCCTGAATATTTTTGAAAAACTGTTTCGTAAGTTCAG
CTAA

##### Protein sequence

MGSSHHHHHHSSGLVPRGSHMIDLRSDTVTKPTEEMRKAMAQAEVGDDVYGEDPTINELERLAA
ETFGKEAALFVPSGTMGNQVSIMAHTQRGDEVILEADSHIF**A**YEVGAMAVLSGVMPHPVPGKNG
AMDPDDVRKAIRPRNIHFPRTSLIAIENTHNRSGGRVVPLENIKEICTIAKEHGINVHIDGARI
FNASIASGVPVKEYAGYADSVMFCLSKGLCAPVGSVVVGDRDFIERARKARKMLGGGMRQAGVL
AAAGIIALTKMVDRLKEDHENARFLALKLKEIGYSVNPEDVKTNMVILRTDNLKVNAHGFIEAL
RNSGVLANAVSDTEIRLVTHKDVSRNDIEEALNIFEKLFRKFS

## *Tm*TA W86A V29G

**DNA sequence**

ATGGGCAGCAGCCATCATCATCATCATCACAGCAGCGGCCTGGTGCCGCGCGGCAGCCATATGA
TCGATCTGCGCAGCGATACCGTGACCAAACCGACAGAAGAAATGCGTAAAGCAATGGCTCAGGC
CGAAGTTGGCGATGAT**GGT**TATGGCGAAGATCCGACCATTAATGAACTGGAACGTCTGGCCGCC
GAAACCTTTGGTAAAGAAGCCGCCCTGTTTGTGCCGAGCGGTACAATGGGTAATCAGGTGAGCA
TTATGGCCCATACCCAGCGCGGTGACGAAGTTATTCTGGAAGCAGATAGTCATATTTTCGCGTA
TGAAGTTGGTGCAATGGCTGTTCTGAGCGGTGTGATGCCGCATCCTGTTCCTGGTAAAAATGGT
GCAATGGACCCTGATGATGTTCGTAAAGCAATTCGTCCGCGTAATATTCATTTTCCGCGTACCA
GTCTGATTGCAATTGAAAATACCCATAATCGTAGCGGTGGTCGCGTTGTTCCGCTGGAAAATAT
TAAGGAAATTTGTACCATCGCCAAAGAACATGGTATTAATGTGCATATTGACGGTGCCCGTATT
TTTAATGCAAGCATTGCAAGTGGTGTTCCGGTGAAAGAATATGCCGGTTATGCCGATAGTGTTA
TGTTTTGTCTGAGTAAAGGTCTGTGTGCCCCGGTTGGTAGCGTGGTTGTTGGTGACCGTGATTT
TATTGAACGTGCACGTAAAGCACGTAAAATGCTGGGTGGTGGTATGCGTCAGGCAGGTGTTCTG
GCAGCTGCAGGTATTATTGCACTGACCAAAATGGTGGATCGCCTGAAAGAAGATCATGAAAATG
CACGCTTTCTGGCACTGAAACTGAAAGAAATTGGCTATAGTGTTAACCCGGAAGATGTGAAAAC
CAATATGGTTATTCTGCGTACCGATAATCTGAAAGTTAATGCCCACGGTTTTATTGAAGCACTG
CGCAATAGTGGCGTGCTGGCAAATGCCGTTAGCGATACCGAAATTCGCCTGGTTACCCATAAAG
ATGTTAGTCGTAATGATATTGAGGAAGCCCTGAATATTTTTGAAAAACTGTTTCGTAAGTTCAG
CTAA

**Protein sequence**

MGSSHHHHHHSSGLVPRGSHMIDLRSDTVTKPTEEMRKAMAQAEVGDD**G**YGEDPTINELERLAA
ETFGKEAALFVPSGTMGNQVSIMAHTQRGDEVILEADSHIFAYEVGAMAVLSGVMPHPVPGKNG
AMDPDDVRKAIRPRNIHFPRTSLIAIENTHNRSGGRVVPLENIKEICTIAKEHGINVHIDGARI
FNASIASGVPVKEYAGYADSVMFCLSKGLCAPVGSVVVGDRDFIERARKARKMLGGGMRQAGVL
AAAGIIALTKMVDRLKEDHENARFLALKLKEIGYSVNPEDVKTNMVILRTDNLKVNAHGFIEAL
RNSGVLANAVSDTEIRLVTHKDVSRNDIEEALNIFEKLFRKFS

***Tm*TA W86A V29G H125I**

**DNA sequence**

ATGGGCAGCAGCCATCATCATCATCATCACAGCAGCGGCCTGGTGCCGCGCGGCAGCCATATGA
TCGATCTGCGCAGCGATACCGTGACCAAACCGACAGAAGAAATGCGTAAAGCAATGGCTCAGGC
CGAAGTTGGCGATGATGGTTATGGCGAAGATCCGACCATTAATGAACTGGAACGTCTGGCCGCC
GAAACCTTTGGTAAAGAAGCCGCCCTGTTTGTGCCGAGCGGTACAATGGGTAATCAGGTGAGCA
TTATGGCCCATACCCAGCGCGGTGACGAAGTTATTCTGGAAGCAGATAGTCATATTTTCGCGTA
TGAAGTTGGTGCAATGGCTGTTCTGAGCGGTGTGATGCCGCATCCTGTTCCTGGTAAAAATGGT
GCAATGGACCCTGATGATGTTCGTAAAGCAATTCGTCCGCGTAATATT**ATT**TTTCCGCGTACCA
GTCTGATTGCAATTGAAAATACCCATAATCGTAGCGGTGGTCGCGTTGTTCCGCTGGAAAATAT
TAAGGAAATTTGTACCATCGCCAAAGAACATGGTATTAATGTGCATATTGACGGTGCCCGTATT
TTTAATGCAAGCATTGCAAGTGGTGTTCCGGTGAAAGAATATGCCGGTTATGCCGATAGTGTTA
TGTTTTGTCTGAGTAAAGGTCTGTGTGCCCCGGTTGGTAGCGTGGTTGTTGGTGACCGTGATTT
TATTGAACGTGCACGTAAAGCACGTAAAATGCTGGGTGGTGGTATGCGTCAGGCAGGTGTTCTG
GCAGCTGCAGGTATTATTGCACTGACCAAAATGGTGGATCGCCTGAAAGAAGATCATGAAAATG
CACGCTTTCTGGCACTGAAACTGAAAGAAATTGGCTATAGTGTTAACCCGGAAGATGTGAAAAC
CAATATGGTTATTCTGCGTACCGATAATCTGAAAGTTAATGCCCACGGTTTTATTGAAGCACTG
CGCAATAGTGGCGTGCTGGCAAATGCCGTTAGCGATACCGAAATTCGCCTGGTTACCCATAAAG
ATGTTAGTCGTAATGATATTGAGGAAGCCCTGAATATTTTTGAAAAACTGTTTCGTAAGTTCAG
CTAA

#### Protein sequence

MGSSHHHHHHSSGLVPRGSHMIDLRSDTVTKPTEEMRKAMAQAEVGDDGYGEDPTINELERLAA
ETFGKEAALFVPSGTMGNQVSIMAHTQRGDEVILEADSHIFAYEVGAMAVLSGVMPHPVPGKNG
AMDPDDVRKAIRPRNI**I**FPRTSLIAIENTHNRSGGRVVPLENIKEICTIAKEHGINVHIDGARI
FNASIASGVPVKEYAGYADSVMFCLSKGLCAPVGSVVVGDRDFIERARKARKMLGGGMRQAGVL
AAAGIIALTKMVDRLKEDHENARFLALKLKEIGYSVNPEDVKTNMVILRTDNLKVNAHGFIEAL
RNSGVLANAVSDTEIRLVTHKDVSRNDIEEALNIFEKLFRKFS

### VIII. Synthesis and characterization of substrates

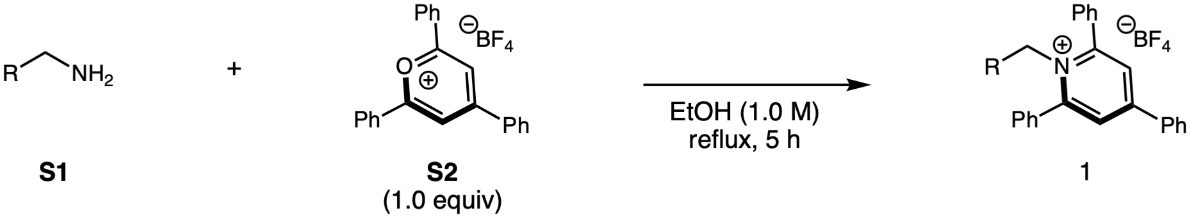


**General Procedure A.** Primary amine **S1** (10.2 mmol, 1.2 equiv) was added to a suspension of 2,4,6-triphenylpyrylium tetrafluoroborate (**S2**, 9.1 mmol, 1.0 equiv) and EtOH (1.0 M) in a round-bottomed flask. The flask was fitted with a refluxing condenser. The mixture was stirred and heated at reflux for 4 h. The mixture was then allowed to cool to room temperature. If product precipitation occurred, the solid was filtered, washed with EtOH (3 x 25 mL), $Et_2O$ (3 x 25 mL), and dried under high vacuum. If product precipitation did not occur during reflux, the solution was diluted with $Et_2O$ (2–3 x volume of EtOH used) and vigorously stirred for 1 h to triturate the product. The resulting solid pyridinium salt was filtered and washed with $Et_2O$ (3 x 25 mL). If the pyridinium salt did not precipitate at this point, the flask containing the reaction mixture and $Et_2O$ was sealed with parafilm and stored in a –27 °C freezer for 1–3 days (or until precipitation occurred). The cold mixture was quickly filtered and washed with $Et_2O$ (3 x 25 mL) to give the corresponding analytically pure pyridinium salt. If the pyridinium salt still did not precipitate, it was subjected to silica gel chromatography with acetone/$CH_2Cl_2$.

Compounds **1b**, **1d-1l**, **1n**, **1o**, and **1r** were prepared according to **General Procedure A**.

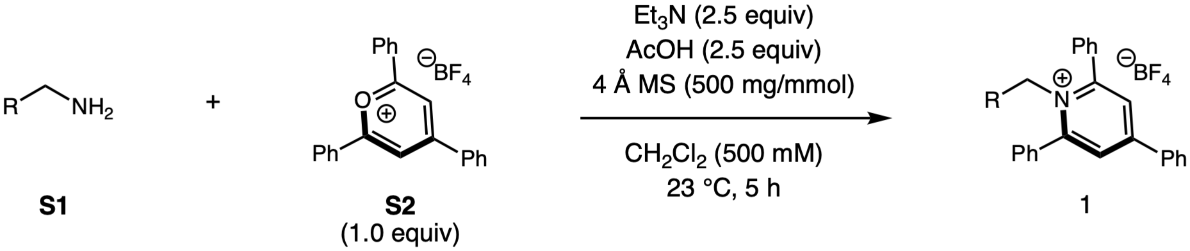


**General Procedure B.** This procedure was performed according to a modification procedure reported by Liao and coworkers.[5] To a dried round bottom flask were added preactivated 4Å MS powder (500 mg per mmol of **S1**), primary amine **S1** (9.0 mmol, 1.0 equiv), and 2,4,6-triphenylpyrylium tetrafluoroborate (**S2**, 9.0 mmol, 1.0 equiv). The flask was evacuated and backfilled with nitrogen and this procedure was repeated for a total of three times. $CH_2Cl_2$ (18 mL, 0.5 M) and $Et_3N$ (18 mmol, 1.82 g/2.5 mL, 2.0 equiv) were then added and the mixture was allowed to stir for 20 min at room temperature. AcOH (18 mmol, 1.08 g/1.0 mL, 2.0 equiv) was added to the reaction mixture, and the resulting mixture was stirred for another 5 h at room temperature. Upon reaction completion as determined by TLC, the mixture was filtered through a short pad of celite. The flask and celite were then rinsed with $CH_2Cl_2$ (25 mL). The filtrate was then washed with 1M aq. HCl (1 × 60 mL), sat. aq. $NaHCO_3$ (1 × 60 mL), and brine (1 × 60 mL). The organic layer was dried over $MgSO_4$, filtered, and concentrated *in vacuo* to afford the crude product as a yellow oil. The crude product was then dissolved in $CH_2Cl_2$ and slowly added to $Et_2O$ under sonication to precipitate the desired pyridinium salt. The resulting suspension was filtered and washed with $Et_2O$ (3 x 10 mL) to afford the analytically pure pyridinium salt as an off-while solid.

Compound **1a**, **1c**, **1m**, **1p**, **1q**, and **1s-1u** were prepared according to **General Procedure B**.

#### Characterization data for pyridinium salts

##### 1-((6-Chloropyridin-3-yl)methyl)-2,4,6-triphenylpyridin-1-ium tetrafluoroborate (1a)

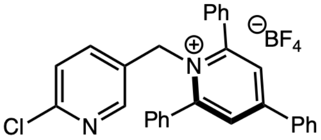


**1a**

$^1$H NMR (500 MHz, DMSO-$d_6$) δ: 8.56 (s, 2H), 8.31 (m, 2H), 7.74 (m, 4H), 7.71 – 7.67 (m, 1H), 7.66 – 7.57 (m, 9H), 7.27 (d, $J$ = 8.4 Hz, 1H), 7.21 (dd, $J$ = 8.4, 2.6 Hz, 1H), 5.70 (s, 2H) ppm. $^{13}$C NMR (126 MHz, DMSO-$d_6$) δ: 156.4, 155.2, 149.6, 148.0, 137.8, 133.1, 132.9, 132.6, 131.0, 129.60, 129.58, 129.2, 129.0, 128.9, 126.4, 123.9, 55.1 ppm. $^{19}$F NMR (471 MHz, DMSO-$d_6$) δ: –148.2, –148.3 ppm. $^{11}$B NMR (160 MHz, DMSO-$d_6$) δ: –1.3 ppm. HRMS (ESI) ($m/z$) for $[M–BF_4]^+$: $C_{29}H_{22}ClN_2$ requires 433.1472, observed 433.1475.

##### 2,4,6-Triphenyl-1-(pyridin-3-ylmethyl)pyridin-1-ium tetrafluoroborate (1b)

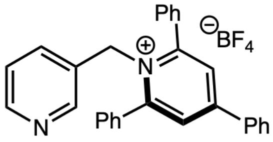


**1b**

$^1$H NMR (500 MHz, DMSO-$d_6$) δ: 8.56 (s, 2H), 8.35 (d, $J$ = 4.8 Hz, 1H), 8.31 (m, 2H), 7.74 (m, 5H), 7.72 – 7.55 (m, 9H), 7.15 (dd, $J$ = 8.0, 4.8 Hz, 1H), 7.10 (d, $J$ = 8.0 Hz, 1H), 5.72 (s, 2H) ppm. $^{13}$C NMR (126 MHz, DMSO-$d_6$) δ: 156.5, 155.1, 148.9, 147.5, 134.1, 133.1, 132.9, 132.6, 131.0, 129.9, 129.6, 129.2, 129.0, 128.9, 126.4, 123.4, 55.8 ppm. $^{19}$F NMR (471

MHz, DMSO-$d_6$) δ: –148.2, –148.3 ppm. $^{11}B$ NMR (160 MHz, DMSO-$d_6$) δ: –1.3 ppm. HRMS (ESI) (*m/z*) for $[M–BF_4]^+$: $C_{29}H_{23}N_2$ requires 399.1861, observed 399.1865.

**1-((6-Methoxypyridin-3-yl)methyl)-2,4,6-triphenylpyridin-1-ium tetrafluoroborate (1c)**

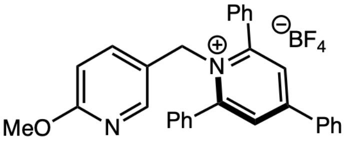


**1c**

$^1H$ NMR (500 MHz, DMSO-$d_6$) δ: 8.52 (s, 2H), 8.29 (m, 2H), 7.77 (m, 4H), 7.72 – 7.56 (m, 9H), 7.29 (d, $J$ = 2.6 Hz, 1H), 6.93 (dd, $J$ = 8.7, 2.6 Hz, 1H), 6.55 (d, $J$ = 8.7 Hz, 1H), 5.64 (s, 2H), 3.73 (s, 3H) ppm. $^{13}C$ NMR (126 MHz, DMSO-$d_6$) δ: 163.0, 156.4, 154.9, 145.3, 137.5, 133.2, 133.1, 132.5, 131.0, 129.6, 129.2, 129.0, 128.9, 126.4, 122.9, 110.3, 55.3, 53.2 ppm. $^{19}F$ NMR (471 MHz, DMSO-$d_6$) δ: –148.2, –148.3 ppm. $^{11}B$ NMR (160 MHz, DMSO-$d_6$) δ: –1.3 ppm. HRMS (ESI) (*m/z*) for $[M–BF_4]^+$: $C_{30}H_{25}N_2O$ requires 429.1967, observed 429.1973.

**1-((2-Methylpyridin-3-yl)methyl)-2,4,6-triphenylpyridin-1-ium tetrafluoroborate (1d)**

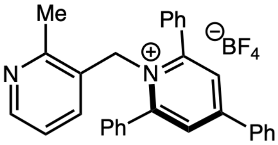


**1d**

$^1H$ NMR (500 MHz, DMSO-$d_6$) δ: 8.57 (s, 2H), 8.32 (m, 2H), 8.23 (dd, $J$ = 4.1, 2.3 Hz, 1H), 7.71 (m, 4H), 7.69 – 7.66 (m, 1H), 7.65 – 7.59 (m, 4H), 7.56 (m, 4H), 7.11 – 7.03 (m, 2H), 5.67 (s, 2H), 1.78 (s, 3H) ppm. $^{13}C$ NMR (126 MHz, DMSO-$d_6$) δ: 156.5, 155.0, 154.4, 148.0, 133.7, 133.0, 132.8, 132.6, 130.9, 129.6, 129.1, 128.9, 128.2, 126.4, 121.6, 55.0, 21.3 ppm. $^{19}F$ NMR (471 MHz, DMSO-$d_6$) δ: –148.3, –148.3 ppm. $^{11}B$ NMR (160 MHz, DMSO-$d_6$) δ: –1.3 ppm. HRMS (ESI) (*m/zm/z*) for $[M–BF_4]^+$: $C_{30}H_{25}N_2$ requires 413.2018, observed 413.2023.

**1-((5-Methylpyridin-3-yl)methyl)-2,4,6-triphenylpyridin-1-ium tetrafluoroborate (1e)**

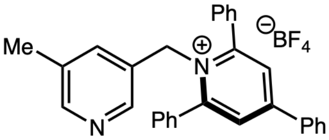


**1e**

$^1H$ NMR (500 MHz, DMSO-$d_6$) δ: 8.55 (s, 2H), 8.31 (m, 2H), 8.19 (d, $J$ = 2.0 Hz, 1H), 7.73 (m, 4H), 7.70 – 7.66 (m, 1H), 7.65 – 7.58 (m, 9H), 6.82 (s, 1H), 5.66 (s, 2H), 2.09 (s, 3H) ppm. $^{13}C$ NMR (126 MHz, DMSO-$d_6$) δ: 156.4, 155.0, 149.2, 144.7, 134.6, 133.1, 133.0, 132.8, 132.6, 130.9, 129.6, 129.4, 129.2, 129.0, 128.9, 126.3, 55.7, 17.5 ppm. $^{19}F$ NMR (471 MHz,

DMSO-$d_6$) δ: –148.2, –148.3 ppm. $^{11}$B NMR (160 MHz, DMSO-$d_6$) δ: –1.3 ppm. HRMS (ESI) (*m/zm/z*) for $[M–BF_4]^+$: $C_{30}H_{25}N_2$ requires 413.2018, observed 413.2024.

**1-((6-Methylpyridin-3-yl)methyl)-2,4,6-triphenylpyridin-1-ium tetrafluoroborate (1f)**

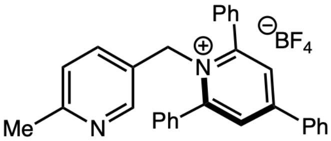


**1f**

$^1$H NMR (500 MHz, DMSO-$d_6$) δ: 8.54 (s, 2H), 8.30 (d, $J$ = 7.1 Hz, 2H), 7.74 (m, 4H), 7.68 (m, 1H), 7.63 (m, 4H), 7.61 – 7.57 (m, 5H), 7.00 (d, $J$ = 8.1 Hz, 1H), 6.95 (dd, $J$ = 8.1, 2.4 Hz, 1H), 5.66 (s, 2H), 2.33 (s, 3H) ppm. $^{13}$C NMR (126 MHz, DMSO-$d_6$) δ: 157.5, 156.4, 155.0, 146.8, 134.3, 133.1, 132.9, 132.6, 131.0, 129.6, 129.2, 129.0, 128.9, 126.8, 126.4, 122.7, 55.6, 23.6 ppm. $^{19}$F NMR (471 MHz, DMSO-$d_6$) δ: –148.2, –148.3 ppm. $^{11}$B NMR (160 MHz, DMSO-$d_6$) δ: –1.3 ppm. HRMS (ESI) (*m/zm/z*) for $[M–BF_4]^+$: $C_{30}H_{25}N_2$ requires 413.2018, observed 413.2023.

**2,4,6-Triphenyl-1-(pyridin-4-ylmethyl)pyridin-1-ium tetrafluoroborate (1g)**

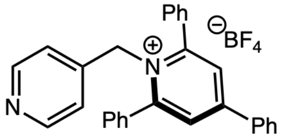


**1g**

$^1$H NMR (500 MHz, DMSO-$d_6$) δ: 8.60 (s, 2H), 8.32 (m, 4H), 7.70 (m, 5H), 7.67 – 7.59 (m, 4H), 7.56 (m, 4H), 6.79 – 6.73 (m, 2H), 5.67 (s, 2H) ppm. $^{13}$C NMR (126 MHz, DMSO-$d_6$) δ: 156.5, 155.3, 149.6, 142.9, 133.0, 132.7, 132.6, 131.0, 129.6, 129.1, 128.93, 128.91, 126.3, 121.1, 56.7 ppm. $^{19}$F NMR (471 MHz, DMSO-$d_6$) δ: –148.2, –148.3 ppm. $^{11}$B NMR (160 MHz, DMSO-$d_6$) δ: –1.3 ppm. HRMS (ESI) (*m/z*) for $[M–BF_4]^+$: $C_{29}H_{23}N_2$ requires 399.1861, observed 399.1868.

**1-((2-Methylpyridin-4-yl)methyl)-2,4,6-triphenylpyridin-1-ium tetrafluoroborate (1h)**

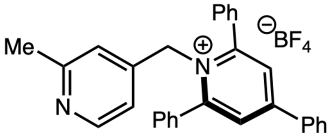


**1h**

$^1$H NMR (500 MHz, DMSO-$d_6$) δ: 8.60 (s, 2H), 8.34 (d, $J$ = 7.1 Hz, 2H), 8.17 (d, $J$ = 6.0 Hz, 1H), 7.69 (m, 5H), 7.66 – 7.62 (m, 2H), 7.60 (d, $J$ = 7.3 Hz, 2H), 7.56 (m, 4H), 6.54 (d, $J$ = 4.2 Hz, 2H), 5.61 (s, 2H), 2.28 (s, 3H) ppm. $^{13}$C NMR (126 MHz, DMSO-$d_6$) δ: 158.1, 156.5, 155.1, 149.0, 142.9, 133.0, 132.68, 132.66, 130.9, 129.6, 129.1, 128.90, 128.89, 126.2, 120.4, 118.2, 56.7, 23.8 ppm. $^{19}$F NMR (471 MHz, DMSO-$d_6$) δ: –148.2,

–148.3 ppm. $^{11}B$ NMR (160 MHz, DMSO-$d_6$) δ: –1.3 ppm. HRMS (ESI) (*m/zm/z*) for $[M–BF_4]^+$: $C_{30}H_{25}N_2$ requires 413.2018, observed 413.2024.

**1-((3-Methylpyridin-4-yl)methyl)-2,4,6-triphenylpyridin-1-ium tetrafluoroborate (1i)**

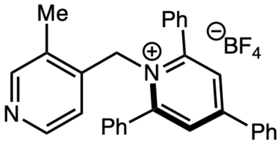


**1i**

$^{1}H$ NMR (500 MHz, DMSO-$d_6$) δ: 8.60 (s, 2H), 8.33 (d, $J$ = 7.1 Hz, 2H), 8.25 (d, $J$ = 5.1 Hz, 1H), 8.10 (s, 1H), 7.72 – 7.66 (m, 5H), 7.65 (d, $J$ = 7.9 Hz, 2H), 7.63 – 7.59 (m, 3H), 7.56 (m, 5H), 6.72 (d, $J$ = 5.2 Hz, 1H), 5.63 (s, 2H), 1.61 (s, 3H) ppm. $^{13}C$ NMR (126 MHz, DMSO-$d_6$) δ: 156.6, 155.2, 150.1, 147.8, 141.3, 133.0, 132.7, 132.6, 131.0, 129.9, 129.6, 129.1, 128.94, 128.92, 126.4, 120.3, 54.6, 14.8 ppm. $^{19}F$ NMR (471 MHz, DMSO-$d_6$) δ: –148.2, –148.3 ppm. $^{11}B$ NMR (160 MHz, DMSO-$d_6$) δ: –1.3 ppm. HRMS (ESI) (*m/zm/z*) for $[M–BF_4]^+$: $C_{30}H_{25}N_2$ requires 413.2018, observed 413.2021.

**1-((3-Fluoropyridin-4-yl)methyl)-2,4,6-triphenylpyridin-1-ium tetrafluoroborate (1j)**

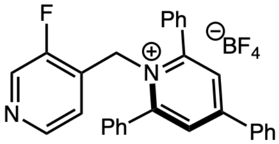


**1j**

$^{1}H$ NMR (500 MHz, DMSO-$d_6$) δ: 8.59 (s, 2H), 8.33 (d, $J$ = 7.1 Hz, 2H), 8.26 (s, 1H), 8.18 (d, $J$ = 5.0 Hz, 1H), 7.76 (m, 4H), 7.70 (m, 1H), 7.64 (m, 4H), 7.59 (m, 4H), 6.87 (m, 1H), 5.81 (s, 2H) ppm. $^{13}C$ NMR (126 MHz, DMSO-$d_6$) δ: 157.1, 156.7, 155.5, 155.0, 145.8 (d, $J$ = 5.1 Hz), 137.5 (d, $J$ = 22.9 Hz), 133.0, 132.7, 132.6, 131.1, 129.7 (d, $J$ = 22.9 Hz), 129.2, 129.1, 129.0, 126.3, 123.1, 52.1 (d, $J$ = 5.1 Hz) ppm. $^{19}F$ NMR (471 MHz, DMSO-$d_6$) δ: –132.2 (d, $J$ = 6.5 Hz), –148.2, –148.3 ppm. $^{11}B$ NMR (160 MHz, DMSO-$d_6$) δ: –1.3 ppm. HRMS (ESI) (*m/zm/z*) for $[M–BF_4]^+$: $C_{29}H_{22}FN_2$ requires 417.1767, observed 417.1776.

**2,4,6-Triphenyl-1-((2-(trifluoromethyl)pyridin-4-yl)methyl)pyridin-1-ium tetrafluoroborate (1k)**

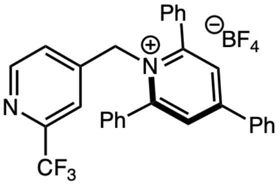


**1k**

$^{1}H$ NMR (500 MHz, DMSO-$d_6$) δ: 8.62 (s, 2H), 8.54 (d, $J$ = 5.1 Hz, 1H), 8.35 (d, $J$ = 7.4 Hz, 2H), 7.73 – 7.53 (m, 13H), 7.24 (dd, $J$ = 5.1, 1.7 Hz, 1H), 7.19 (s, 1H), 5.78 (s, 2H) ppm. $^{13}C$ NMR (126 MHz, DMSO-$d_6$) δ: 156.5, 155.4, 150.3, 146.3 (q, $J$ = 34.1 Hz), 145.4, 133.0, 132.7, 131.0, 129.6, 129.2, 129.0, 128.9, 126.3, 124.8, 121.2 (q, $J$ = 274.4 Hz), 119.0 (q, $J$ = 2.8 Hz), 117.9, 56.7 ppm. $^{19}F$ NMR (471 MHz, DMSO-$d_6$) δ: –66.7, –148.2, –148.3 ppm. $^{11}B$ NMR (160 MHz, DMSO-$d_6$) δ: –1.3 ppm. HRMS (ESI) (*m/zm/z*) for $[M–BF_4]^+$: $C_{30}H_{22}F_3N_2$ requires 467.1735, observed 467.1746.

**2,4,6-Triphenyl-1-(pyridin-2-ylmethyl)pyridin-1-ium tetrafluoroborate (1l)**

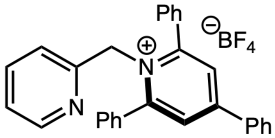


**1l**

$^{1}H$ NMR (500 MHz, DMSO-$d_6$) δ: 8.52 (s, 2H), 8.44 (d, $J$ = 4.8 Hz, 1H), 8.30 (d, $J$ = 7.6 Hz, 2H), 7.74 – 7.46 (m, 14H), 7.25 (dd, $J$ = 7.6, 4.8 Hz, 1H), 6.70 (d, $J$ = 7.6 Hz, 1H), 5.72 (s, 2H) ppm. $^{13}C$ NMR (126 MHz, DMSO-$d_6$) δ: 156.7, 154.8, 152.7, 149.1, 136.9, 133.1, 133.0, 132.5, 130.8, 129.6, 128.9, 128.82, 128.76, 125.7, 123.2, 121.9, 58.6 ppm. $^{19}F$ NMR (471 MHz, DMSO-$d_6$) δ: –148.3, –148.3 ppm. $^{11}B$ NMR (160 MHz, DMSO-$d_6$) δ: –1.3 ppm. HRMS (ESI) (*m/zm/z*) for $[M–BF_4]^+$: $C_{29}H_{23}N_2$ requires 399.1861, observed 399.1869.

**2,4,6-Triphenyl-1-(pyrimidin-5-ylmethyl)pyridin-1-ium tetrafluoroborate (1m)**

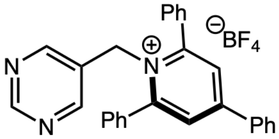


**1m**

$^{1}H$ NMR (500 MHz, DMSO-$d_6$) δ: 8.95 (s, 1H), 8.56 (s, 2H), 8.31 (d, $J$ = 7.0 Hz, 2H), 8.09 (s, 2H), 7.77 (m, 4H), 7.72 – 7.57 (m, 9H), 5.75 (s, 2H) ppm. $^{13}C$ NMR (126 MHz, DMSO-$d_6$) δ: 157.4, 156.4, 155.2, 155.1, 133.1, 132.9, 132.6, 131.1, 129.6, 129.2, 129.1, 128.9, 128.5, 126.4, 53.9 ppm. $^{19}F$ NMR (471 MHz, DMSO-$d_6$) δ: –148.2, –148.3 ppm. $^{11}B$ NMR (160 MHz, DMSO-$d_6$) δ: –1.3 ppm. HRMS (ESI) (*m/z*) for $[M–BF_4]^+$: $C_{28}H_{22}N_3$ requires 400.1814, observed 400.1822.

**2,4,6-Triphenyl-1-(pyrazin-2-ylmethyl)pyridin-1-ium tetrafluoroborate (1n)**

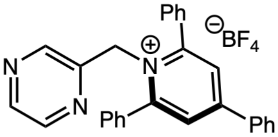


**1n**

$^{1}H$ NMR (500 MHz, DMSO-$d_6$) δ: 8.54 (s, 2H), 8.51 (dd, $J$ = 2.6, 1.5 Hz, 1H), 8.47 (d, $J$ = 2.6 Hz, 1H), 8.30 (d, $J$ = 7.2 Hz, 2H), 7.85 (d, $J$ = 1.4 Hz, 1H), 7.71 – 7.50 (m, 13H), 5.83 (s, 2H) ppm. $^{13}C$ NMR (126 MHz, DMSO-$d_6$) δ: 156.7, 155.1, 149.0, 144.1, 143.9, 143.5, 133.1, 132.9, 132.6, 131.0, 129.6, 129.0, 128.93, 128.89, 125.9, 56.8 ppm. $^{19}F$ NMR (471 MHz, DMSO-$d_6$) δ: –148.2, –148.3 ppm. $^{11}B$ NMR (160 MHz, DMSO-$d_6$) δ: –1.3 ppm. HRMS (ESI) ($m/z$) for $[M–BF_4]^+$: $C_{28}H_{22}N_3$ requires 400.1814, observed 400.1821.

##### 2,4,6-Triphenyl-1-(quinolin-6-ylmethyl)pyridin-1-ium tetrafluoroborate (1o)

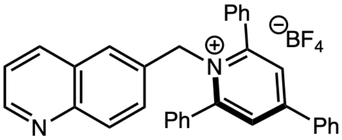


**1o**

$^{1}H$ NMR (500 MHz, DMSO-$d_6$) δ: 8.86 (dd, $J$ = 4.2, 1.7 Hz, 1H), 8.61 (s, 2H), 8.35 (d, $J$ = 7.4 Hz, 2H), 8.18 (dd, $J$ = 8.8, 1.7 Hz, 1H), 7.78 – 7.66 (m, 6H), 7.64 (m, 2H), 7.58 (m, 2H), 7.55 – 7.47 (m, 5H), 7.24 (d, $J$ = 2.2 Hz, 1H), 7.03 (dd, $J$ = 8.8, 2.2 Hz, 1H), 5.84 (s, 2H) ppm. $^{13}C$ NMR (126 MHz, DMSO-$d_6$) δ: 156.6, 155.0, 151.1, 146.8, 136.0, 133.1, 132.9, 132.6, 132.2, 130.9, 129.6, 129.3, 129.1, 128.89, 128.87, 127.34, 127.33, 126.3, 125.7, 122.0, 57.6 ppm. $^{19}F$ NMR (471 MHz, DMSO-$d_6$) δ: –148.2, –148.3 ppm. $^{11}B$ NMR (160 MHz, DMSO-$d_6$) δ: –1.3 ppm. HRMS (ESI) ($m/z$) for $[M–BF_4]^+$: $C_{33}H_{25}N_2$ requires 449.2018, observed 449.2028.

##### 1-((5,6-Dimethoxypyridin-3-yl)methyl)-2,4,6-triphenylpyridin-1-ium tetrafluoroborate (1p)

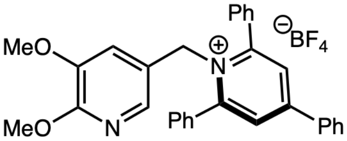


**1p**

$^{1}H$ NMR (500 MHz, DMSO-$d_6$) δ: 8.50 (s, 2H), 8.28 (d, $J$ = 7.5 Hz, 2H), 7.77 (m, 4H), 7.70 – 7.59 (m, 9H), 6.91 (s, 1H), 6.33 (s, 1H), 5.61 (s, 2H), 3.74 (s, 3H), 3.50 (s, 3H) ppm. $^{13}C$ NMR (126 MHz, DMSO-$d_6$) δ: 156.4, 155.0, 153.5, 143.2, 134.8, 133.22, 133.20, 132.6, 131.0, 129.7, 129.4, 129.1, 128.9, 126.4, 123.5, 116.7, 55.40, 55.36, 53.2 ppm. $^{19}F$ NMR (471 MHz, DMSO-$d_6$) δ: –148.2, –148.3 ppm. $^{11}B$ NMR (160 MHz, DMSO-$d_6$) δ: –1.3 ppm. HRMS (ESI) ($m/z$) for $[M–BF_4]^+$: $C_{31}H_{27}N_2O_2$ requires 459.2073, observed 459.2086.

##### 1-([2,2'-Bipyridin]-5-ylmethyl)-2,4,6-triphenylpyridin-1-ium tetrafluoroborate (1q)

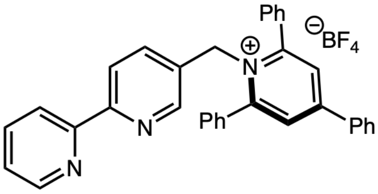


**1q**

$^{1}H$ NMR (500 MHz, DMSO-$d_6$) δ: 8.64 (dd, $J$ = 4.8, 0.8 Hz, 1H), 8.57 (s, 2H), 8.31 (d, $J$ = 7.2 Hz, 2H), 8.23 (d, $J$ = 7.9 Hz, 1H), 8.11 (d, $J$ = 8.4 Hz, 1H), 7.91 (m, 1H), 7.87 (d, $J$ = 2.4 Hz, 1H), 7.77 (m, 4H), 7.69 (m, 1H), 7.66 – 7.55 (m, 8H), 7.44 (ddd, $J$ = 7.6, 4.8, 1.8 Hz, 1H), 7.25 (dd, $J$ = 8.4, 2.4 Hz, 1H), 5.77 (s, 2H) ppm. $^{13}C$ NMR (126 MHz, DMSO-$d_6$) δ: 156.5, 155.2, 154.5, 154.4, 149.4, 147.3, 137.5, 135.4, 133.2, 133.0, 132.6, 131.1, 130.3, 129.6, 129.3, 129.1, 128.9, 126.4, 124.5, 120.5, 119.9, 55.8 ppm. $^{19}F$ NMR (471 MHz, DMSO-$d_6$) δ: –148.2, –148.3 ppm. $^{11}B$ NMR (128 MHz, DMSO-$d_6$) δ: –1.3 ppm. HRMS (ESI) (*m/z*) for $[M–BF_4]^+$: $C_{34}H_{26}N_3$ requires 476.2127, observed 476.2140.

##### 2,4,6-triphenyl-1-(thiazol-2-ylmethyl)pyridin-1-ium tetrafluoroborate (1r)

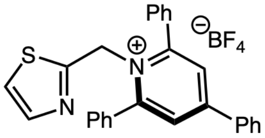


**1r**

$^{1}H$ NMR (500 MHz, DMSO-$d_6$) δ: 8.54 (s, 2H), 8.30 (d, $J$ = 7.1 Hz, 2H), 7.72 (d, $J$ = 3.2 Hz, 1H), 7.71 – 7.60 (m, 10H), 7.60 – 7.53 (m, 4H), 5.89 (s, 2H) ppm. $^{13}C$ NMR (126 MHz, DMSO-$d_6$) δ: 161.5, 156.5, 155.3, 142.2, 133.1, 132.7, 132.6, 131.0, 129.6, 128.92, 128.91, 128.88, 125.9, 122.5, 55.2 ppm. $^{19}F$ NMR (471 MHz, DMSO-$d_6$) δ: –148.2, –148.3 ppm. $^{11}B$ NMR (160 MHz, DMSO-$d_6$) δ: –1.3 ppm. HRMS (ESI) (*m/z*) for $[M–BF_4]^+$: $C_{27}H_{21}N_2S$ requires 405.1425, observed 405.1435.

##### 1-(oxazol-2-ylmethyl)-2,4,6-triphenylpyridin-1-ium tetrafluoroborate (1s)

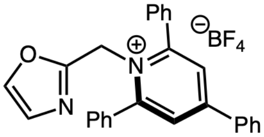


**1s**

$^{1}H$ NMR (500 MHz, DMSO-$d_6$) δ: 8.57 (s, 2H), 8.30 (d, $J$ = 7.2 Hz, 2H), 7.91 (s, 1H), 7.71 – 7.59 (m, 14H), 7.17 (s, 1H), 5.69 (s, 2H) ppm. $^{13}C$ NMR (126 MHz, DMSO-$d_6$) δ: 156.59, 156.55, 155.7, 140.7, 133.0, 132.7, 132.2, 131.1, 129.6, 129.04, 129.00, 128.9, 127.7, 126.1, 51.7 ppm. $^{19}F$ NMR (471 MHz, $CDCl_3$) δ: –143.5, –143.5 ppm. $^{11}B$ NMR (160 MHz, DMSO-$d_6$) δ: –1.3 ppm. HRMS (ESI) (*m/z*) for $[M–BF_4]^+$: $C_{27}H_{21}N_2O$ requires 389.1654, observed 389.1664.

##### 1-((5-methylisoxazol-3-yl)methyl)-2,4,6-triphenylpyridin-1-ium tetrafluoroborate (1t)

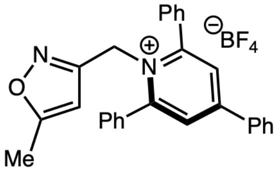


**1t**

$^{1}H$ NMR (500 MHz, DMSO-$d_6$) δ: 8.55 (s, 2H), 8.30 (d, $J$ = 7.2 Hz, 2H), 7.72 – 7.56 (m, 13H), 5.75 (s, 1H), 5.55 (s, 2H), 2.27 (s, 3H) ppm. $^{13}C$ NMR (126 MHz, DMSO-$d_6$) δ: 170.7, 158.4, 156.4, 155.3, 133.0, 132.7, 132.4, 131.0, 129.6, 128.9, 126.01, 125.98, 100.5, 51.0, 11.7 ppm. $^{19}F$ NMR (471 MHz, DMSO-$d_6$) δ: –148.2, –148.3 ppm. $^{11}B$ NMR (160 MHz, DMSO-$d_6$) δ: 3.5 ppm. HRMS (ESI) ($m/z$) for $[M–BF_4]^+$: $C_{28}H_{23}N_2O$ requires 403.1810, observed 403.1821.

**1-((1-methyl-1H-pyrazol-5-yl)methyl)-2,4,6-triphenylpyridin-1-ium tetrafluoroborate (1u)**

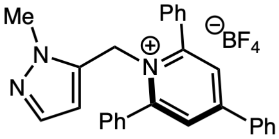


**1u**

$^{1}H$ NMR (500 MHz, DMSO-$d_6$) δ: 8.55 (s, 2H), 8.30 (d, $J$ = 7.2 Hz, 2H), 7.73 – 7.60 (m, 13H), 7.25 (d, $J$ = 2.0 Hz, 1H), 6.03 (d, $J$ = 2.0 Hz, 1H), 5.60 (s, 2H), 2.94 (s, 3H) ppm. $^{13}C$ NMR (126 MHz, DMSO-$d_6$) δ: 156.3, 155.1, 138.0, 135.5, 133.0, 132.7, 132.5, 131.0, 129.6, 129.03, 128.95, 128.9, 126.3, 105.8, 50.4, 35.5 ppm. $^{19}F$ NMR (471 MHz, DMSO-$d_6$) δ: –148.2, –148.3 ppm. $^{11}B$ NMR (160 MHz, DMSO-$d_6$) δ: –1.3 ppm. HRMS (ESI) ($m/z$) for $[M–BF_4]^+$: $C_{28}H_{24}N_3$ requires 402.1970, observed 402.1980.

### IX. Synthesis and characterization of products

Racemic amino acids **3a–3u** were synthesized using **General Procedure C**. Amino ester Schiff base **S3** was synthesized according to the procedure reported by Matsumoto and coworkers.[6]

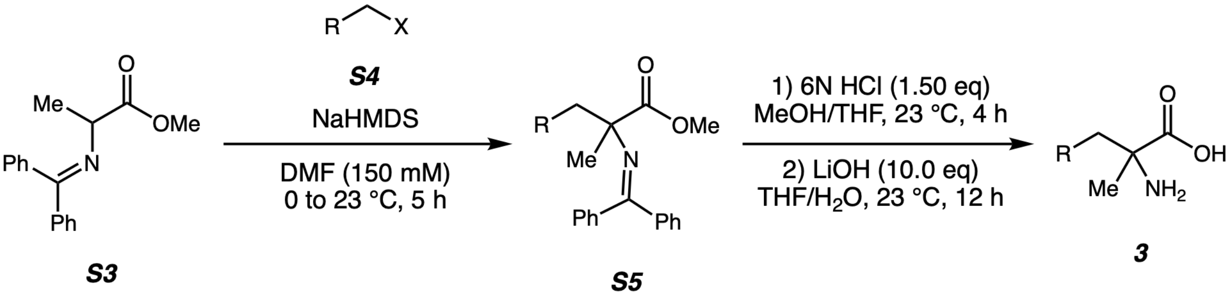


**General Procedure C.** To a round-bottom flask was added the Schiff base **S3** (1.80 g, 6.75 mmol, 1.50 equiv) and the flask was evacuated and backfilled with nitrogen and this procedure was repeated for a total of three times. Anhydrous DMF (15 mL, 0.30 M) was added, and 1.0 M NaHMDS in THF (6.93 mL, 6.93 mmol, 1.54 equiv) was then added slowly at 0 °C over 20 min. The resulting mixture was stirred at 0 °C for an additional 30 min. To this mixture was subsequently added a solution of the alkyl halide **S4** (4.50 mmol, 1.00 equiv) in anhydrous DMF (15 mL, 0.30 M) at 0 °C over 10 min. The reaction mixture was then allowed to warm to room temperature and stirred for additional 5 h. Upon the completion of the reaction as determined by TLC, the reaction mixture was quenched by the addition of sat. aq. $NH_4Cl$ (20 mL). The resulting mixture was transferred to a separatory funnel, and the layers were separated. The aqueous layer was extracted with EtOAc (3 × 40 mL). The combined organic layers were washed with 3M aq. LiCl (2 × 20 mL) and brine (1 × 20 mL), dried over $Na_2SO_4$, filtered, and concentrated *in vacuo* to afford the crude product as a yellow oil. The crude product was subjected to flash chromatography on silica gel with the aid of a Biotage Isolera to afford amino ester **S5** as a yellow oil.

To a solution of amino ester **S5** (4.5 mmol) in a solution of MeOH/THF (1:1, 22.5 mL, 0.2 M) at room temperature was added 6 M aq. HCl (210 µL, 6.75 mmol, 1.50 equiv). The resulting mixture was stirred at room temperature for 4 h. Upon the completion of the reaction as determined by TLC, the organic solvent was removed *in vacuo* with the aid of a rotary evaporator. The resulting residue was diluted with $H_2O$ (10 mL) and washed with $Et_2O$ (1 × 20 mL). The resulting aqueous layer was concentrated *in vacuo* with the aid of a rotary evaporator to provide the crude amino ester as a yellow oil, which was directly used in saponification without further purification.

To the crude amino ester (4.5 mmol) was added a solution of THF/$H_2O$ (4:1, 45 mL, 0.1 M) at room temperature. To this mixture was added LiOH (1.08 g, 45 mmol, 10 equiv) and the resulting mixture was stirred at room temperature for 12 h. Upon the completion of the reaction as determined by LCMS, the organic solvent was removed *in vacuo* with the aid of a rotary evaporator. The resulting mixture was diluted with $H_2O$ (5 mL) and centrifuged (4500 rpm, 30 min). The resulting supernatant was concentrated *in vacuo* with the aid of a rotary evaporator and further purified with C18 column with the aid of a Biotage Selekt (10g cartridge, 0–100% MeCN/$H_2O$ over 10 CVs) to afford the amino acid **3** as a white solid.

#### Characterization data for amino acid products

##### (*S*)-2-Amino-3-(6-chloropyridin-3-yl)-2-methylpropanoic acid (3a)

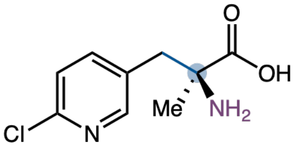


**3a**

$^1H$ NMR (400 MHz, $D_2O$+HCl) δ: 8.24 (d, *J* = 2.6 Hz, 1H), 7.78 (dd, *J* = 8.3, 2.6 Hz, 1H), 7.53 (d, *J* = 8.3 Hz, 1H), 3.37 (d, *J* = 14.6 Hz, 1H), 3.21 (d, *J* = 14.6 Hz, 1H), 1.63 (s, 3H) ppm. $^{13}C$ NMR (101 MHz, $D_2O$+HCl) δ: 172.8, 149.8, 149.60, 142.5, 129.0, 125.2, 60.3, 38.5, 21.3 ppm. HRMS (ESI) (*m/z*) for $[M+H]^+$ $C_9H_{12}ClN_2O_2$ requires 215.0587, observed 215.0590.

**3a** was prepared according to General Procedure using $\textit{Tm}TA^{Het}$ in technical triplicates, $n = 3$. Yields were determined by LC-MS analysis. Enantiomeric ratios (e.r.) were determined by chiral HPLC analysis without derivatization using two connected Chiralpak ZWIX(–) columns.

HPLC analysis conditions: two connected CHIRALPAK ZWIX columns (4 mm × 25 cm, 3 µm), 49:49:2 MeOH/THF/$H_2O$ supplemented with 50 mM formic acid and 25 mM diethylamine, flow rate = 0.5 mL/min, wavelength = 258 nm, 25 °C. $t_R$ = 27.6 (minor) and 28.8 (major) min.

**Yield with 0.09 mol% $\textit{Tm}TA^{Het}$:** average yield: (95 ± 3)% (n = 3: 97.6%, 94.5%, 91.6%)

**Yield with 0.05 mol% $\textit{Tm}TA^{Het}$:** average yield: (73 ± 5)% (n = 3: 67.8%, 72.6%, 77.2%)

**Enantioselectivity:** average e.r.: >99:1 (n = 3: >99:1 e.r., >99:1 e.r., >99:1 e.r.)

##### (*S*)-2-Amino-2-methyl-3-(pyridin-3-yl)propanoic acid (3b)

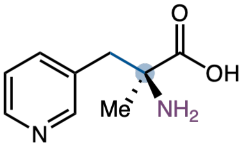


**3b**

$^1H$ NMR (400 MHz, $D_2O$+HCl) δ: 8.49 (d, *J* = 5.0 Hz, 1H), 8.40 (s, 1H), 7.78 (d, *J* = 8.0 Hz, 1H), 7.47 (dd, *J* = 8.0, 5.0 Hz, 1H), 3.31 (d, *J* = 14.4 Hz, 1H), 3.07 (d, *J* = 14.4 Hz, 1H), 1.56 (s, 3H) ppm. $^{13}C$ NMR (101 MHz, $D_2O$+HCl) δ: 175.4, 149.1, 147.6, 139.4, 131.0, 124.5, 61.9, 39.8, 22.1 ppm. HRMS (ESI) (*m/z*) for $[M+H]^+$ $C_9H_{13}N_2O_2$ requires 181.0977, observed 181.0976.

**3b** was prepared according to General Procedure using $\textit{Tm}TA^{Het}$ in technical triplicates, n = 3. Yields were determined by LC-MS analysis. Enantiomeric ratios (e.r.) were determined by chiral HPLC analysis without derivatization using two connected Chiralpak ZWIX(–) columns.

HPLC analysis conditions: two connected CHIRALPAK ZWIX columns (4 mm × 25 cm, 3 μm), 49:49:2 MeOH/THF/$H_2O$ supplemented with 50 mM formic acid and 25 mM diethylamine, flow rate = 0.5 mL/min, wavelength = 258 nm, 25 °C. $t_R$ = 33.91 (minor) and 35.04 (major) min.

**Yield with 0.09 mol% *Tm*$TA^{Het}$:** average yield: (91 ± 6)% (n = 3: 85.6%, 90.1%, 98.0%)

**Yield with 0.05 mol% *Tm*$TA^{Het}$:** average yield: (73 ± 5)% (n = 3: 69.8%, 79.2%, 70.1%)

**Enantioselectivity:** average e.r.: >99:1 (n = 3: >99:1 e.r., >99:1 e.r., >99:1 e.r.)

##### (*S*)-2-amino-3-(6-methoxypyridin-3-yl)-2-methylpropanoic acid (3c)

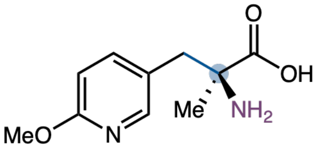


**3c**

$^{1}H$ NMR (500 MHz, $D_2O$+HCl) δ: 8.19 (dd, *J* = 9.0, 2.6 Hz, 1H), 8.14 (d, *J* = 2.6 Hz, 1H), 7.39 (d, *J* = 9.0 Hz, 1H), 4.15 (s, 3H), 3.34 (d, *J* = 14.6 Hz, 1H), 3.19 (d, *J* = 14.6 Hz, 1H), 1.60 (s, 3H) ppm. $^{13}C$ NMR (126 MHz, $D_2O$+HCl) δ: 174.2, 161.2, 148.6, 140.5, 124.7, 110.9, 61.2, 57.4, 38.4, 21.7 ppm. HRMS (ESI) (*m/z*) for $[M+H]^+$ $C_{10}H_{15}N_2O_3$ requires 211.1083, observed 211.1086.

**3c** was prepared according to General Procedure using *Tm*$TA^{Het}$ in technical triplicates, n = 3. Yields were determined by LC-MS analysis. Enantiomeric ratios (e.r.) were determined by chiral HPLC analysis without derivatization using two connected Chiralpak ZWIX(–) columns.

HPLC analysis conditions: two connected CHIRALPAK ZWIX columns (4 mm × 25 cm, 3 μm), 49:49:2 MeOH/THF/H2O supplemented with 50 mM formic acid and 25 mM diethylamine, flow rate = 0.5 mL/min, wavelength = 258 nm, 25 °C. $t_R$ = 24.16 (minor) and 25.45 (major) min.

**Yield with 0.09 mol% *Tm*$TA^{Het}$:** average yield: (94 ± 1)% (n = 3: 94.5%, 93.3%, 93.2%)

**Yield with 0.05 mol% *Tm*$TA^{Het}$:** average yield: (51 ± 3)% (n = 3: 48.0%, 53.4%, 52.7%)

**Enantioselectivity:** average e.r.: >99:1 (n = 3: >99:1 e.r., >99:1 e.r., >99:1 e.r.)

##### (*S*)-2-amino-2-methyl-3-(2-methylpyridin-3-yl)propanoic acid (3d)

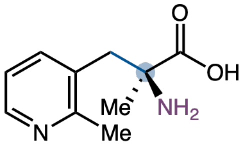


**3d**

$^{1}H$ NMR (400 MHz, $D_2O$+HCl) δ: 8.60 (d, $J$ = 6.0 Hz, 1H), 8.41 (d, $J$ = 8.0 Hz, 1H), 7.88 (dd, $J$ = 8.0, 6.0 Hz, 1H), 3.49 (Abq, $J$ = 14.6 Hz, Δν = 10.2 Hz, 2H), 2.78 (s, 3H), 1.64 (s, 3H) ppm. $^{13}C$ NMR (101 MHz, $D_2O$+HCl) δ: 172.9, 153.6, 148.4, 140.1, 133.3, 124.6, 60.3, 37.4, 21.0, 17.6 ppm. HRMS (ESI) (*m/z*) for $[M+H]^+$ $C_{10}H_{15}N_2O_2$ requires 195.1134, observed 195.1136.

**3d** was prepared according to General Procedure using $\textit{Tm}TA^{Het}$ in technical triplicates, n = 3. Yields were determined by LC-MS analysis. Enantiomeric ratios (e.r.) were determined by chiral HPLC analysis without derivatization using two connected Chiralpak ZWIX(–) columns.

HPLC analysis conditions: two connected CHIRALPAK ZWIX columns (4 mm × 25 cm, 3 µm), 49:49:2 MeOH/THF/H2O supplemented with 50 mM formic acid and 25 mM diethylamine, flow rate = 0.5 mL/min, wavelength = 258 nm, 25 °C. $t_R$ = 26.91 (minor) and 29.50 (major) min.

**Yield with 0.09 mol% $\textit{Tm}TA^{Het}$:** average yield: (62 ± 0)% (n = 3: 62.7%, 62.1%, 62.7%)

**Enantioselectivity:** average e.r.: 97:3 (n = 3: 97:3 e.r., 97:3 e.r., 97:3 e.r.)

##### (*S*)-2-amino-2-methyl-3-(5-methylpyridin-3-yl)propanoic acid (3e)

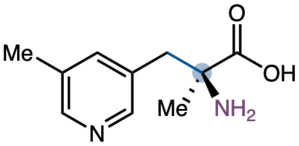


**3e**

$^{1}H$ NMR (400 MHz, $D_2O$+HCl) δ: 8.62 (s, 1H), 8.54 (s, 1H), 8.34 (s, 1H), 3.51 (d, $J$ = 14.5 Hz, 1H), 3.41 (d, $J$ = 14.5 Hz, 1H), 2.54 (s, 3H), 1.64 (s, 3H) ppm. $^{13}C$ NMR (101 MHz, $D_2O$+HCl) δ: 172.6, 149.2, 140.4, 139.3, 139.0, 133.5, 60.2, 38.6, 21.3, 17.6 ppm. HRMS (ESI) (*m/z*) for $[M+H]^+$ $C_{10}H_{15}N_2O_2$ requires 195.1134, observed 195.1136.

**3e** was prepared according to General Procedure using $\textit{Tm}TA^{Het}$ in technical triplicates, n = 3. Yields were determined by LC-MS analysis. Enantiomeric ratios (e.r.) were determined by chiral HPLC analysis without derivatization using two connected Chiralpak ZWIX(–) columns.

HPLC analysis conditions: two connected CHIRALPAK ZWIX columns (4 mm × 25 cm, 3 µm), 49:49:2 MeOH/THF/H2O supplemented with 50 mM formic acid and 25 mM diethylamine, flow rate = 0.5 mL/min, wavelength = 258 nm, 25 °C. $t_R$ = 31.73 (minor) and 32.81 (major) min.

**Yield with 0.09 mol% $\textit{Tm}TA^{Het}$:** average yield: (86 ± 5)% (n = 3: 82.4%, 92.1%, 84.2%)

**Enantioselectivity:** average e.r.: >99:1 (n = 3: >99:1 e.r., >99:1 e.r., >99:1 e.r.)

#### (*S*)-2-amino-2-methyl-3-(6-methylpyridin-3-yl)propanoic acid (3f)

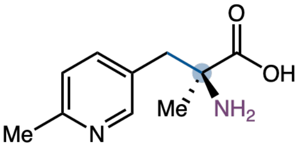


**3f**

$^1H$ NMR (400 MHz, $D_2O$+HCl) δ: 8.54 (d, *J* = 2.2 Hz, 1H), 8.34 (dd, *J* = 8.4, 2.2 Hz, 1H), 7.88 (d, *J* = 8.4 Hz, 1H), 3.49 (d, *J* = 14.5 Hz, 1H), 3.38 (d, *J* = 14.5 Hz, 1H), 2.77 (s, 3H), 1.64 (s, 3H) ppm. $^{13}C$ NMR (101 MHz, $D_2O$+HCl) δ: 172.7, 153.7, 148.1, 141.0, 131.0, 128.2, 60.3, 38.4, 21.3, 18.7 ppm. HRMS (ESI) (*m/z*) for $[M+H]^+$ $C_{10}H_{15}N_2O_2$ requires 195.1134, observed 195.1136.

**3f** was prepared according to General Procedure using $\textit{Tm}TA^{Het}$ in technical triplicates, n = 3. Yields were determined by LC-MS analysis. Enantiomeric ratios (e.r.) were determined by chiral HPLC analysis without derivatization using two connected Chiralpak ZWIX(–) columns.

HPLC analysis conditions: two connected CHIRALPAK ZWIX columns (4 mm × 25 cm, 3 µm), 49:49:2 MeOH/THF/H2O supplemented with 50 mM formic acid and 25 mM diethylamine, flow rate = 0.5 mL/min, wavelength = 258 nm, 25 °C. $t_R$ = 23.37 (minor) and 24.84 (major) min.

**Yield with 0.09 mol% $\textit{Tm}TA^{Het}$:** average yield: (79 ± 5)% (n = 3: 85.2%, 76.1%, 76.2%)

**Enantioselectivity:** average e.r.: >99:1 (n = 3: >99:1 e.r., >99:1 e.r., >99:1 e.r.)

#### (*S*)-2-amino-2-methyl-3-(pyridin-4-yl)propanoic acid (3g)

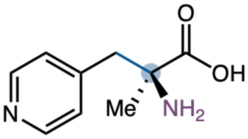


**3g**

$^1H$ NMR (400 MHz, $D_2O$+HCl) δ: 8.67 (d, *J* = 5.8 Hz, 2H), 7.74 (d, *J* = 5.8 Hz, 2H), 3.46 (d, *J* = 13.7 Hz, 1H), 3.28 (d, *J* = 13.7 Hz, 1H), 1.60 (s, 3H) ppm. $^{13}C$ NMR (101 MHz, $D_2O$+HCl) δ: 174.6, 152.1, 143.8, 127.7, 61.7, 42.4, 22.2 ppm. HRMS (ESI) (*m/z*) for $[M+H]^+$ $C_9H_{13}N_2O_2$ requires 181.0977, observed 181.0978.

**3g** was prepared according to General Procedure using $\textit{Tm}TA^{Het}$ in technical triplicates, n = 3. Yields were determined by LC-MS analysis. Enantiomeric ratios (e.r.) were determined by chiral HPLC analysis without derivatization using two connected Chiralpak ZWIX(–) columns.

HPLC analysis conditions: two connected CHIRALPAK ZWIX columns (4 mm × 25 cm, 3 µm), 49:49:2 MeOH/THF/H2O supplemented with 50 mM formic acid and 25 mM diethylamine, flow rate = 0.5 mL/min, wavelength = 258 nm, 25 °C. $t_R$ = 26.07 (minor) and 28.84 (major) min.

**Yield with 0.09 mol% *Tm*TA$^{Het}$:** average yield: (99 ± 0)% (n = 3: 99.3%, 99.9%, 99.9%)

**Yield with 0.05 mol% *Tm*TA$^{Het}$:** average yield: (69 ± 5)% (n = 3: 74.7%, 66.2%, 67.6%)

**Enantioselectivity:** average e.r.: >99:1 (n = 3: >99:1 e.r., >99:1 e.r., >99:1 e.r.)

##### (*S*)-2-amino-2-methyl-3-(2-methylpyridin-4-yl)propanoic acid (3h)

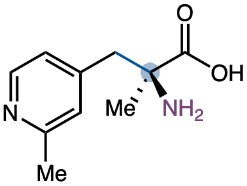


**3h**

$^{1}H$ NMR (400 MHz, $D_2O$+HCl) δ: 8.58 (d, $J$ = 6.2 Hz, 1H), 7.78 (s, 1H), 7.75 (d, $J$ = 6.2 Hz, 1H), 3.55 (d, $J$ = 13.7 Hz, 1H), 3.42 (d, $J$ = 13.7 Hz, 1H), 2.77 (s, 3H), 1.66 (s, 3H) ppm. $^{13}C$ NMR (101 MHz, $D_2O$+HCl) δ: 172.6, 154.3, 154.0, 140.3, 129.6, 126.0, 60.3, 41.8, 21.6, 18.9 ppm. HRMS (ESI) (*m/z*) for $[M+H]^+$ $C_{10}H_{15}N_2O_2$ requires 195.1134, observed 195.1137.

**3h** was prepared according to General Procedure using *Tm*TA$^{Het}$ in technical triplicates, n = 3. Yields were determined by LC-MS analysis. Enantiomeric ratios (e.r.) were determined by chiral HPLC analysis without derivatization using two connected Chiralpak ZWIX(–) columns.

HPLC analysis conditions: two connected CHIRALPAK ZWIX columns (4 mm × 25 cm, 3 µm), 49:49:2 MeOH/THF/H2O supplemented with 50 mM formic acid and 25 mM diethylamine, flow rate = 0.5 mL/min, wavelength = 258 nm, 25 °C. $t_R$ = 23.64 (minor) and 26.96 (major) min.

**Yield with 0.09 mol% *Tm*TA$^{Het}$:** average yield: (77 ± 4)% (n = 3: 81.4%, 76.2%, 74.0%)

**Enantioselectivity:** average e.r.: >99:1 (n = 3: >99:1 e.r., >99:1 e.r., >99:1 e.r.)

##### (*S*)-2-amino-2-methyl-3-(3-methylpyridin-4-yl)propanoic acid (3i)

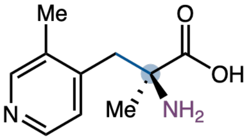


**3i**

$^{1}H$ NMR (400 MHz, $D_2O$+HCl) δ: 8.64 (s, 1H), 8.58 (d, $J$ = 6.1 Hz, 1H), 7.90 (d, $J$ = 6.1 Hz, 1H), 3.55 (q, $J$ = 14.1 Hz, 2H), 2.52 (s, 3H), 1.66 (s, 3H) ppm. $^{13}C$ NMR (101 MHz, $D_2O$+HCl) δ: 172.7, 154.0, 141.5, 139.1, 138.0, 128.7, 60.3, 38.7, 21.3, 16.4 ppm. HRMS (ESI) (*m/z*) for $[M+H]^+$ $C_{10}H_{15}N_2O_2$ requires 195.1134, observed 195.1137.

**3i** was prepared according to General Procedure using $\textit{Tm}\text{TA}^{\text{Het}}$ in technical triplicates, n = 3. Yields were determined by LC-MS analysis. Enantiomeric ratios (e.r.) were determined by chiral HPLC analysis without derivatization using two connected Chiralpak ZWIX(–) columns.

HPLC analysis conditions: two connected CHIRALPAK ZWIX columns (4 mm × 25 cm, 3 µm), 49:49:2 MeOH/THF/H2O supplemented with 50 mM formic acid and 25 mM diethylamine, flow rate = 0.5 mL/min, wavelength = 258 nm, 25 °C. $t_R$ = 38.90 (minor) and 43.03 (major) min.

**Yield with 0.09 mol% $\textit{Tm}\text{TA}^{\text{Het}}$:** average yield: (63 ± 1)% (n = 3: 61.7%, 63.9%, 63.7%)

**Enantioselectivity:** average e.r.: >99:1 (n = 3: >99:1 e.r., >99:1 e.r., >99:1 e.r.)

#### (*S*)-2-amino-3-(3-fluoropyridin-4-yl)-2-methylpropanoic acid (3j)

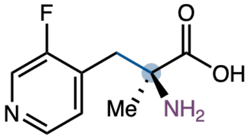


**3j**

$^{1}H$ NMR (400 MHz, $D_2O$+HCl) δ: 8.62 (s, 1H), 8.47 (d, *J* = 5.4 Hz, 1H), 7.65 (d, *J* = 5.4 Hz, 1H), 3.40 (d, *J* = 14.0 Hz, 1H), 3.33 (d, *J* = 14.0 Hz, 1H), 1.60 (s, 3H) ppm. $^{13}C$ NMR (101 MHz, $D_2O$+HCl) δ: 174.4, 158.9 (d, *J* = 252.9 Hz), 142.5 (d, *J* = 4.8 Hz), 136.2 (d, *J* = 14.1 Hz), 134.9 (d, *J* = 30.6 Hz), 128.6 (d, *J* = 2.2 Hz), 61.5, 35.4, 21.9 ppm. $^{19}F$ NMR (376 MHz, $D_2O$+HCl) δ: –126.1 ppm. HRMS (ESI) (*m/z*) for $[M+H]^+$ $C_9H_{12}FN_2O_2$ requires 199.0883, observed 199.0887.

**3j** was prepared according to General Procedure using $\textit{Tm}\text{TA}^{\text{Het}}$ in technical triplicates, n = 3. Yields were determined by LC-MS analysis. Enantiomeric ratios (e.r.) were determined by chiral HPLC analysis without derivatization using two connected Chiralpak ZWIX(–) columns.

HPLC analysis conditions: two connected CHIRALPAK ZWIX columns (4 mm × 25 cm, 3 µm), 49:49:2 MeOH/THF/H2O supplemented with 50 mM formic acid and 25 mM diethylamine, flow rate = 0.5 mL/min, wavelength = 258 nm, 25 °C. $t_R$ = 24.99 (minor) and 29.15 (major) min.

**Yield with 0.09 mol% $\textit{Tm}\text{TA}^{\text{Het}}$:** average yield: (88 ± 4)% (n = 3: 86.4%, 85.3%, 93.6%)

**Enantioselectivity:** average e.r.: >99:1 (n = 3: >99:1 e.r., >99:1 e.r., >99:1 e.r.)

#### (*S*)-2-amino-2-methyl-3-(2-(trifluoromethyl)pyridin-4-yl)propanoic acid (3k)

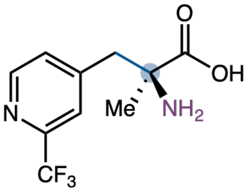



**3k**

$^1H$ NMR (400 MHz, $D_2O$+HCl) δ: 8.62 (d, *J* = 5.0 Hz, 1H), 7.76 (s, 1H), 7.58 (d, *J* = 5.0 Hz, 1H), 3.46 (d, *J* = 14.0 Hz, 1H), 3.30 (d, *J* = 14.0 Hz, 1H), 1.63 (s, 3H) ppm. $^{13}C$ NMR (101 MHz, $D_2O$+HCl) δ: 172.5, 149.7, 146.9 (q, *J* = 35.2 Hz), 145.9, 129.1, 122.9 (q, *J* = 3.5 Hz), 122.5, 119.8, 60.1, 41.3, 21.4 ppm. $^{19}F$ NMR (376 MHz, $D_2O$+HCl) δ: –67.7 ppm. HRMS (ESI) (*m/z*) for $[M+H]^+$ $C_{10}H_{12}F_3N_2O_2$ requires 249.0851, observed 249.0861.

**3k** was prepared according to General Procedure using $\textit{Tm}TA^{Het}$ in technical triplicates, n = 3. Yields were determined by LC-MS analysis. Enantiomeric ratios (e.r.) were determined by chiral HPLC analysis without derivatization using two connected Chiralpak ZWIX(–) columns.

HPLC analysis conditions: two connected CHIRALPAK ZWIX columns (4 mm × 25 cm, 3 µm), 49:49:2 MeOH/THF/H2O supplemented with 50 mM formic acid and 25 mM diethylamine, flow rate = 0.5 mL/min, wavelength = 258 nm, 25 °C. $t_R$ = 24.51 (minor) and 28.87 (major) min.

**Yield with 0.3 mol% $\textit{Tm}TA^{Het}$:** average yield: (52 ± 8)% (n = 3: 45.3%, 50.4%, 60.1%)

**Enantioselectivity:** average e.r.: >99:1 (n = 3: >99:1 e.r., >99:1 e.r., >99:1 e.r.)

#### (*S*)-2-amino-2-methyl-3-(pyridin-2-yl)propanoic acid (3l)

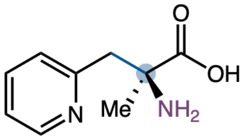



**3l**

$^1H$ NMR (400 MHz, $D_2O$+HCl) δ: 8.56 (d, *J* = 5.1 Hz, 1H), 8.00 (td, *J* = 7.8, 1.9 Hz, 1H), 7.56 – 7.45 (m, 2H), 3.43 (d, *J* = 15.2 Hz, 1H), 3.31 (d, *J* = 15.2 Hz, 1H), 1.59 (s, 3H) ppm. $^{13}C$ NMR (101 MHz, $D_2O$+HCl) δ: 175.7, 154.2, 147.1, 140.1, 125.8, 123.7, 61.4, 42.0, 22.3 ppm. HRMS (ESI) (*m/z*) for $[M+H]^+$ $C_9H_{13}N_2O_2$ requires 181.0977, observed 181.0979.

**3l** was prepared according to General Procedure using $\textit{Tm}TA^{Het}$ in technical triplicates, n = 3. Yields were determined by LC-MS analysis. Enantiomeric ratios (e.r.) were determined by chiral HPLC analysis without derivatization using two connected Chiralpak ZWIX(–) columns.

HPLC analysis conditions: two connected CHIRALPAK ZWIX columns (4 mm × 25 cm, 3 µm), 49:49:2 MeOH/THF/H2O supplemented with 50 mM formic acid and 25 mM diethylamine, flow rate = 0.5 mL/min, wavelength = 258 nm, 25 °C. $t_R$ = 20.53 (minor) and 26.91 (major) min.

**Yield with 0.09 mol% $\textit{Tm}TA^{Het}$:** average yield: (88 ± 7)% (n = 3: 87.8%, 95.2%, 80.8%)

**Yield with 0.05 mol% *Tm*TA$^{Het}$:** average yield: (53 ± 2)% (n = 3: 51.2%, 53.8%, 54.8%)

**Enantioselectivity:** average e.r.: >99:1 (n = 3: >99:1 e.r., >99:1 e.r., >99:1 e.r.)

##### (*S*)-2-amino-2-methyl-3-(pyrimidin-5-yl)propanoic acid (3m)

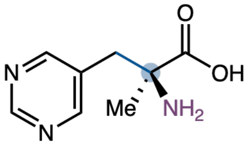


**3m**

$^{1}H$ NMR (500 MHz, $D_2O$+HCl) δ: 9.10 (s, 1H), 8.76 (s, 2H), 3.35 (d, $J$ = 14.6 Hz, 1H), 3.25 (d, $J$ = 14.6 Hz, 1H), 1.56 (s, 3H) ppm. $^{13}C$ NMR (126 MHz, $D_2O$+HCl) δ: 173.1, 158.3, 156.1, 128.8, 60.5, 36.9, 21.4 ppm. HRMS (ESI) (*m/z*) for $[M+H]^+$ $C_8H_{12}N_3O_2$ requires 182.0930, observed 182.0932.

**3m** was prepared according to General Procedure using *Tm*TA$^{Het}$ in technical triplicates, n = 3. Yields were determined by LC-MS analysis. Enantiomeric ratios (e.r.) were determined by chiral HPLC analysis without derivatization using two connected Chiralpak ZWIX(–) columns.

HPLC analysis conditions: two connected CHIRALPAK ZWIX columns (4 mm × 25 cm, 3 µm), 49:49:2 MeOH/THF/H2O supplemented with 50 mM formic acid and 25 mM diethylamine, flow rate = 0.5 mL/min, wavelength = 258 nm, 25 °C. $t_R$ = 27.35 (minor) and 28.76 (major) min.

**Yield with 0.09 mol% *Tm*TA$^{Het}$:** average yield: (81 ± 5)% (n = 3: 79.4%, 86.4%, 77.2%)

**Enantioselectivity:** average e.r.: >99:1 (n = 3: >99:1 e.r., >99:1 e.r., >99:1 e.r.)

##### (*S*)-2-amino-2-methyl-3-(pyrazin-2-yl)propanoic acid (3n)

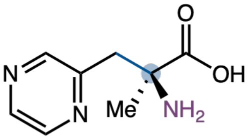


**3n**

$^{1}H$ NMR (400 MHz, $D_2O$+HCl) δ: 8.68 – 8.65 (m, 1H), 8.60 (s, 1H), 8.56 (d, $J$ = 2.8 Hz, 1H), 3.63 (d, $J$ = 16.0 Hz, 1H), 3.45 (d, $J$ = 16.1 Hz, 1H), 1.69 (s, 3H) ppm. $^{13}C$ NMR (101 MHz, $D_2O$+HCl) δ: 173.2, 151.7, 144.8, 143.8, 142.2, 59.5, 39.7, 22.2 ppm. HRMS (ESI) (*m/z*) for $[M+H]^+$ $C_8H_{12}N_3O_2$ requires 182.0930, observed 182.0932.

**3n** was prepared according to General Procedure using *Tm*TA$^{Het}$ in technical triplicates, n = 3. Yields were determined by LC-MS analysis. Enantiomeric ratios (e.r.) were determined by chiral HPLC analysis without derivatization using two connected Chiralpak ZWIX(–) columns.

HPLC analysis conditions: two connected CHIRALPAK ZWIX columns (4 mm × 25 cm, 3 µm), 49:49:2 MeOH/THF/H2O supplemented with 50 mM formic acid and 25 mM diethylamine, flow rate = 0.5 mL/min, wavelength = 258 nm, 25 °C. $t_R$ = 23.33 (minor) and 27.84 (major) min.

**Yield with 0.09 mol% *Tm*$TA^{Het}$:** average yield: (52 ± 1)% (n = 3: 52.4%, 51.1%, 53.8%)

**Enantioselectivity:** average e.r.: >99:1 (n = 3: >99:1 e.r., >99:1 e.r., >99:1 e.r.)

##### (*S*)-2-amino-2-methyl-3-(quinolin-6-yl)propanoic acid (3o)

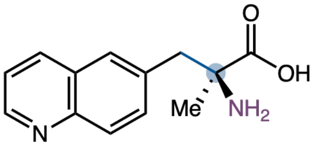


**3o**

$^1H$ NMR (400 MHz, $D_2O$+HCl) δ: 9.16 – 9.08 (m, 2H), 8.26 – 8.16 (m, 2H), 8.08 (dd, *J* = 8.6, 5.6 Hz, 1H), 8.01 (d, *J* = 8.6 Hz, 1H), 3.63 (d, *J* = 14.3 Hz, 1H), 3.45 (d, *J* = 14.3 Hz, 1H), 1.70 (s, 3H) ppm. $^{13}C$ NMR (101 MHz, $D_2O$+HCl) δ: 173.3, 147.6, 144.3, 136.90, 136.88, 135.8, 130.5, 129.0, 122.1, 120.9, 60.8, 41.9, 21.6 ppm. HRMS (ESI) (*m/z*) for $[M+H]^+$ $C_{13}H_{15}N_2O_2$ requires 231.1134, observed 231.1140.

**3o** was prepared according to General Procedure using *Tm*$TA^{Het}$ in technical triplicates, n = 3. Yields were determined by LC-MS analysis. Enantiomeric ratios (e.r.) were determined by HPLC following Fmoc–OSu derivatization.

HPLC analysis conditions: CHIRALCEL IC column (4.6 mm × 25 cm, 5 micron), 90:10 hexanes: EtOH (0.1% trifluoroacetic acid (TFA)), flow rate = 1.0 mL/min, monitoring wavelength = 260 nm, 30 °C, 30 min. $t_R$ = 15.07 (minor) and 24.83 (major) min.

**Yield with 0.09 mol% *Tm*$TA^{Het}$:** average yield: (80 ± 5)% (n = 3: 73.9%, 80.3%, 84.5%)

**Enantioselectivity:** average e.r.: >99:1 (n = 3: >99:1 e.r., >99:1 e.r., >99:1 e.r.)

##### (*S*)-2-amino-3-(5,6-dimethoxypyridin-3-yl)-2-methylpropanoic acid (3p)

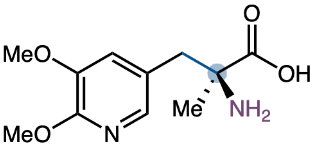


**3p**

$^1H$ NMR (600 MHz, $D_2O$+HCl) δ: 7.56 (s, 1H), 7.28 (s, 1H), 4.02 (s, 3H), 3.90 (s, 3H), 3.34 (d, *J* = 14.8 Hz, 1H), 3.12 (d, *J* = 14.8 Hz, 1H), 1.65 (s, 3H) ppm. $^{13}C$ NMR (126 MHz, $D_2O$+HCl) δ: 173.6, 153.7, 144.3, 135.1, 123.6, 121.1, 60.7, 55.9, 54.7, 38.9, 21.5 ppm. HRMS (ESI) (*m/z*) for $[M+H]^+$ $C_{11}H_{17}N_2O_4$ requires 241.1188, observed 241.1195.

**3p** was prepared according to General Procedure using $\textit{Tm}TA^{Het}$ in technical triplicates, n = 3. Yields were determined by LC-MS analysis. Enantiomeric ratios (e.r.) were determined by HPLC following Fmoc–OSu derivatization.

HPLC analysis conditions: CHIRALCEL IC column (4.6 mm × 25 cm, 5 micron), 80:20 hexanes: EtOH (0.1% trifluoroacetic acid (TFA)), flow rate = 1.0 mL/min, monitoring wavelength = 260 nm, 30 °C, 30 min. $t_R$ = 5.05 (minor) and 5.87 (major) min.

**Yield with 0.09 mol% $\textit{Tm}TA^{Het}$:** average yield: (65 ± 3)% (n = 3: 67.9%, 63.2%, 62.6%)

**Enantioselectivity:** average e.r.: >99:1 (n = 3: >99:1 e.r., >99:1 e.r., >99:1 e.r.)

##### (*S*)-3-([2,2'-bipyridin]-5-yl)-2-amino-2-methylpropanoic acid (3q)

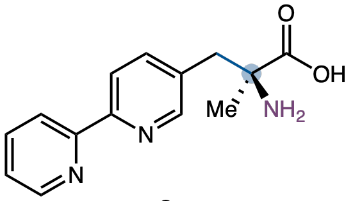


**3q**

$^{1}H$ NMR (500 MHz, $D_2O$+HCl) δ: 8.49 (d, *J* = 3.7 Hz, 1H), 8.30 (d, *J* = 2.4 Hz, 1H), 7.90 – 7.82 (m, 2H), 7.79 (d, *J* = 8.1 Hz, 1H), 7.68 (dd, *J* = 8.1, 2.3 Hz, 1H), 7.40 (m, 1H), 3.05 (d, *J* = 13.4 Hz, 1H), 2.74 (d, *J* = 13.4 Hz, 1H), 1.32 (s, 3H) ppm. $^{13}C$ NMR (126 MHz, $D_2O$+HCl) δ: 183.3, 154.8, 153.4, 149.8, 148.8, 139.5, 138.4, 134.1, 124.3, 122.1, 121.7, 59.4, 43.4, 25.6 ppm. HRMS (ESI) (*m/z*) for $[M+H]^+$ $C_{14}H_{16}N_3O_2$ requires 258.1243, observed 258.1250.

**3q** was prepared according to General Procedure using $\textit{Tm}TA^{Het}$ in technical triplicates, n = 3. Yields were determined by LC-MS analysis. Enantiomeric ratios (e.r.) were determined by HPLC following Fmoc–OSu derivatization.

HPLC analysis conditions: CHIRALCEL IG column (4.6 mm × 25 cm, 5 micron), 80:20 hexanes: EtOH (0.1% trifluoroacetic acid (TFA)), flow rate = 1.0 mL/min, monitoring wavelength = 260 nm, 30 °C, 30 min. $t_R$ = 8.54 (minor) and 9.82 (major) min.

**Yield with 0.09 mol% $\textit{Tm}TA^{Het}$:** average yield: (77 ± 2)% (n = 3: 78.9%, 75.0%, 75.7%)

**Enantioselectivity:** average e.r.: >99:1 (n = 3: >99:1 e.r., >99:1 e.r., >99:1 e.r.)

##### (*S*)-2-amino-2-methyl-3-(thiazol-2-yl)propanoic acid (3r)

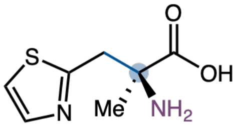


**3r**

$^1H$ NMR (400 MHz, $D_2O$+HCl) δ: 7.80 (s, 1H), 7.57 (s, 1H), 3.70 (d, $J$ = 15.7 Hz, 1H), 3.47 (d, $J$ = 15.7 Hz, 1H), 1.63 (s, 3H) ppm. $^{13}C$ NMR (101 MHz, $D_2O$+HCl) δ: 175.3, 164.4, 142.2, 121.1, 61.6, 38.7, 22.4 ppm. HRMS (ESI) (*m/z*) for $[M+H]^+$ $C_7H_{11}N_2O_2S$ requires 187.0541, observed 187.0544.

**3r** was prepared according to General Procedure using $\textit{Tm}\text{TA}^{\text{Het}}$ in technical triplicates, n = 3. Yields were determined by LC-MS analysis. Enantiomeric ratios (e.r.) were determined by HPLC following Fmoc–OSu derivatization.

HPLC analysis conditions: CHIRALCEL IC column (4.6 mm × 25 cm, 5 micron), 80:20 hexanes: EtOH (0.1% trifluoroacetic acid (TFA)), flow rate = 1.0 mL/min, monitoring wavelength = 260 nm, 30 °C, 30 min. $t_R$ = 5.95 (minor) and 6.85 (major) min.

**Yield with 0.09 mol% $\textit{Tm}\text{TA}^{\text{Het}}$:** average yield: (64 ± 4)% (n = 3: 60.4%, 66.2%, 66.7%)

**Yield with 0.3 mol% $\textit{Tm}\text{TA}^{\text{Het}}$:** average yield: (82 ± 3)% (n = 3: 84.2%, 84.3%, 78.3%)

**Enantioselectivity:** average e.r.: >99:1 (n = 3: >99:1 e.r., >99:1 e.r., >99:1 e.r.)

##### (*S*)-2-amino-2-methyl-3-(oxazol-2-yl)propanoic acid (3s)

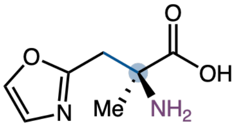


**3s**

$^1H$ NMR (500 MHz, $D_2O$+HCl) δ: 8.01 (s, 1H), 7.31 (s, 1H), 3.69 (d, $J$ = 16.0 Hz, 1H), 3.57 (d, $J$ = 16.0 Hz, 1H), 1.78 (s, 3H) ppm. $^{13}C$ NMR (126 MHz, $D_2O$+HCl) δ: 172.9, 159.1, 141.4, 126.2, 59.2, 34.6, 22.2 ppm. HRMS (ESI) (*m/z*) for $[M+H]^+$ $C_7H_{11}N_2O_3$ requires 171.0770, observed 171.0770.

**3s** was prepared according to General Procedure using $\textit{Tm}\text{TA}^{\text{Het}}$ in technical triplicates, n = 3. Yields were determined by LC-MS analysis. Enantiomeric ratios (e.r.) were determined by HPLC following Fmoc–OSu derivatization.

HPLC analysis conditions: CHIRALCEL IC column (4.6 mm × 25 cm, 5 micron), 90:10 hexanes: EtOH (0.1% trifluoroacetic acid (TFA)), flow rate = 1.0 mL/min, monitoring wavelength = 260 nm, 30 °C, 30 min. $t_R$ = 10.78 (minor) and 13.65 (major) min.

**Yield with 0.09 mol% $\textit{Tm}\text{TA}^{\text{Het}}$:** average yield: (90 ± 6)% (n = 3: 84.3%, 96.9%, 87.8%)

**Enantioselectivity:** average e.r.: >99:1 (n = 3: >99:1 e.r., >99:1 e.r., >99:1 e.r.)

#### (*S*)-2-amino-2-methyl-3-(5-methylisoxazol-3-yl)propanoic acid (3t)

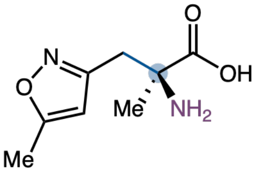


**3t**

$^1H$ NMR (500 MHz, $D_2O$+HCl) δ: 6.13 (s, 1H), 3.33 (d, $J$ = 15.3 Hz, 1H), 3.16 (d, $J$ = 15.3 Hz, 1H), 2.42 (s, 3H), 1.62 (s, 3H) ppm. $^{13}C$ NMR (126 MHz, $D_2O$+HCl) δ: 174.8, 171.8, 158.9, 102.8, 60.2, 33.1, 22.4, 11.4 ppm. HRMS (ESI) (*m/z*) for $[M+H]^+$ $C_8H_{13}N_2O_3$ requires 185.0926, observed 185.0930.

**3t** was prepared according to General Procedure using $\textit{Tm}TA^{Het}$ in technical triplicates, n = 3. Yields were determined by LC-MS analysis. Enantiomeric ratios (e.r.) were determined by HPLC following Fmoc–OSu derivatization.

HPLC analysis conditions: CHIRALCEL IG column (4.6 mm × 25 cm, 5 micron), 90:10 hexanes: EtOH (0.1% trifluoroacetic acid (TFA)), flow rate = 1.0 mL/min, monitoring wavelength = 260 nm, 30 °C, 30 min. $t_R$ = 16.98 (major) and 23.82 (minor) min.

**Yield with 0.09 mol% $\textit{Tm}TA^{Het}$:** average yield: (57 ± 2)% (n = 3: 56.0%, 55.1%, 59.5%)

**Enantioselectivity:** average e.r.: >99:1 (n = 3: >99:1 e.r., >99:1 e.r., >99:1 e.r.)

#### (*S*)-2-amino-2-methyl-3-(1-methyl-1H-pyrazol-5-yl)propanoic acid (3u)

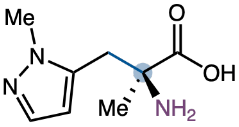


**3u**

$^1H$ NMR (500 MHz, $D_2O$+HCl) δ: 7.98 (d, $J$ = 2.9 Hz, 1H), 6.61 (d, $J$ = 2.9 Hz, 1H), 3.95 (s, 3H), 3.50 (d, $J$ = 15.9 Hz, 1H), 3.40 (d, $J$ = 15.9 Hz, 1H), 1.63 (s, 3H) ppm. $^{13}C$ NMR (126 MHz, $D_2O$+HCl) δ: 172.2, 140.9, 134.6, 109.2, 59.1, 35.7, 31.4, 21.6 ppm. HRMS (ESI) (*m/z*) for $[M+H]^+$ $C_8H_{14}N_3O_2$ requires 184.1086, observed 184.1088.

**3u** was prepared according to General Procedure using $\textit{Tm}TA^{Het}$ in technical triplicates, n = 3. Yields were determined by LC-MS analysis. Enantiomeric ratios (e.r.) were determined by HPLC following Fmoc–OSu derivatization.

HPLC analysis conditions: CHIRALCEL IC column (4.6 mm × 25 cm, 5 micron), 90:10 hexanes: EtOH (0.1% trifluoroacetic acid (TFA)), flow rate = 1.0 mL/min, monitoring wavelength = 260 nm, 30 °C, 30 min. $t_R$ = 13.38 (minor) and 14.44 (major) min.

**Yield with 0.09 mol% *Tm*TA$^{Het}$:** average yield: $(20 \pm 2)\%$ (n = 3: 17.7%, 20.2%, 22.2%)

**Enantioselectivity:** average e.r.: >99:1 (n = 3: >99:1 e.r., >99:1 e.r., >99:1 e.r.)

### X. HPLC calibration curves of amino acid products

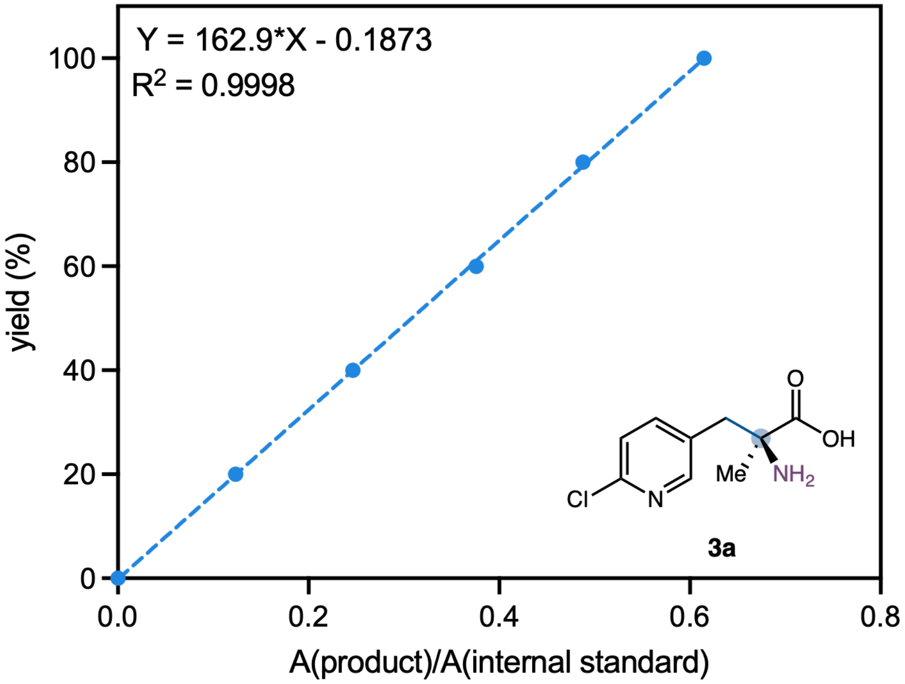


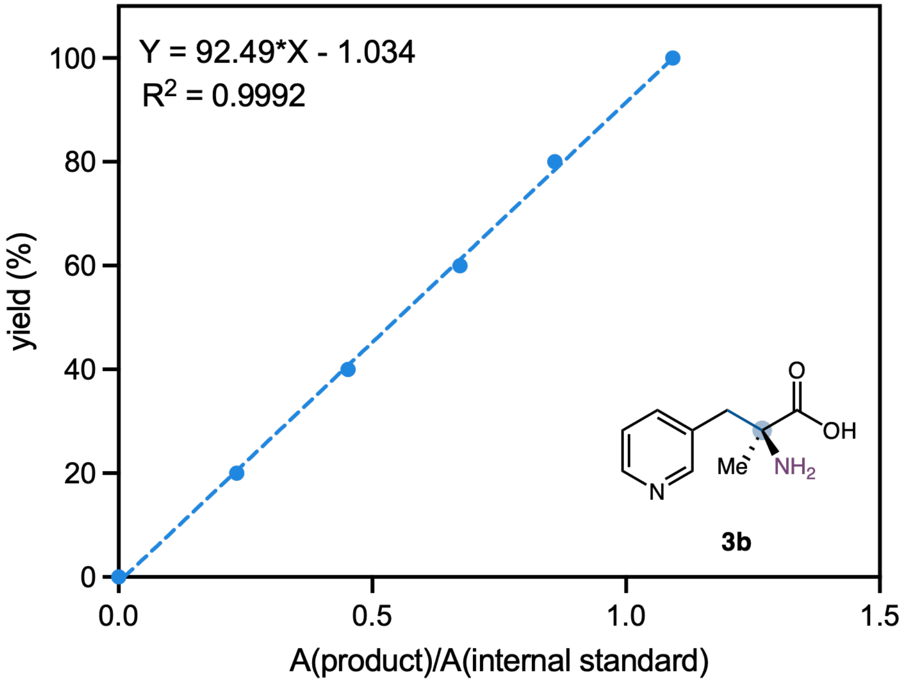

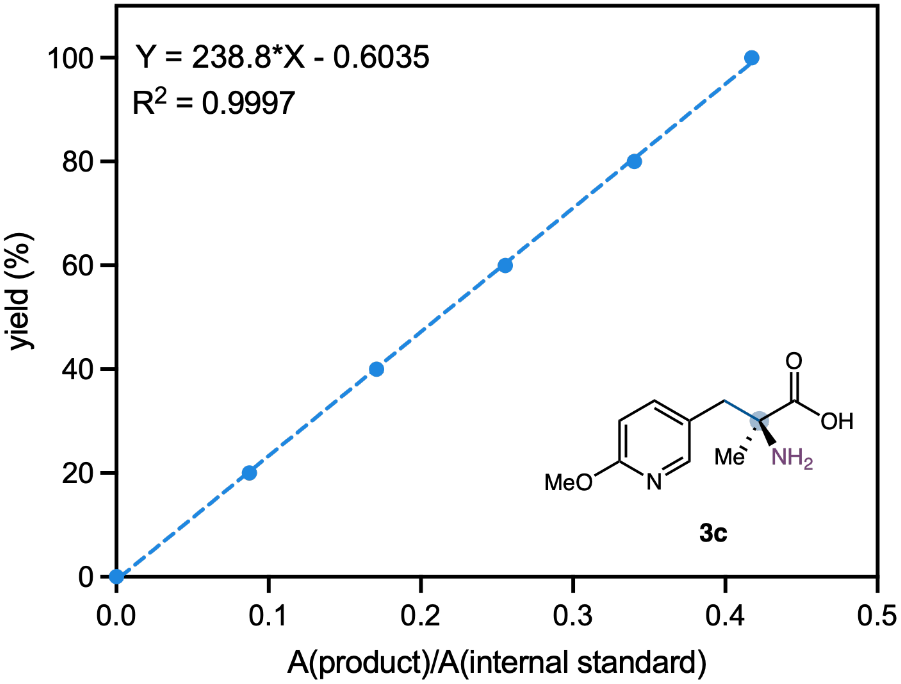


$Y = 238.8*X - 0.6035$
$R^2 = 0.9997$
yield (%)
100
80
60
40
20
0
0.0
0.1
0.2
0.3
0.4
0.5
A(product)/A(internal standard)
O
OH
Me
$NH_2$
MeO
N
**3c**


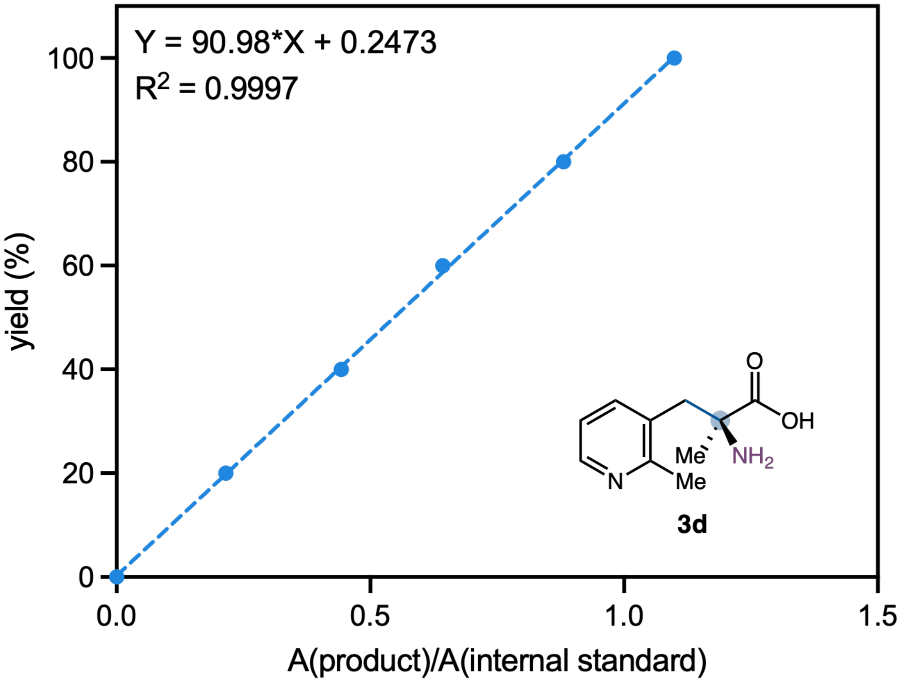


$Y = 90.98*X + 0.2473$
$R^2 = 0.9997$
yield (%)
100
80
60
40
20
0
0.0
0.5
1.0
1.5
A(product)/A(internal standard)
O
OH
Me
$NH_2$
Me
N
**3d**

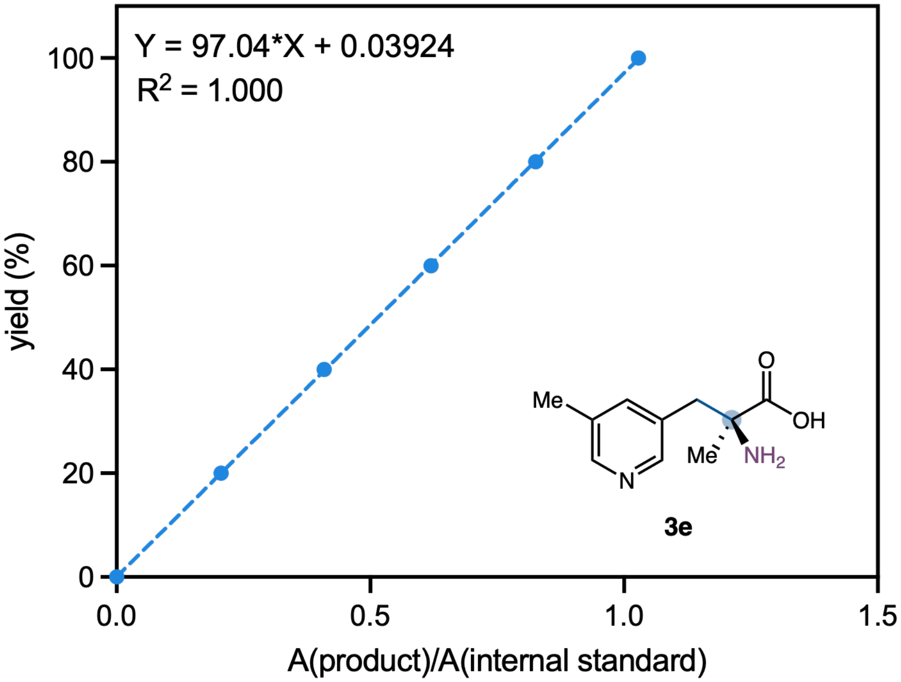

$Y = 97.04*X + 0.03924$
$R^2 = 1.000$
yield (%)
100
80
60
40
20
0
0.0
0.5
1.0
1.5
A(product)/A(internal standard)
Me
N
O
OH
Me
$NH_2$
**3e**


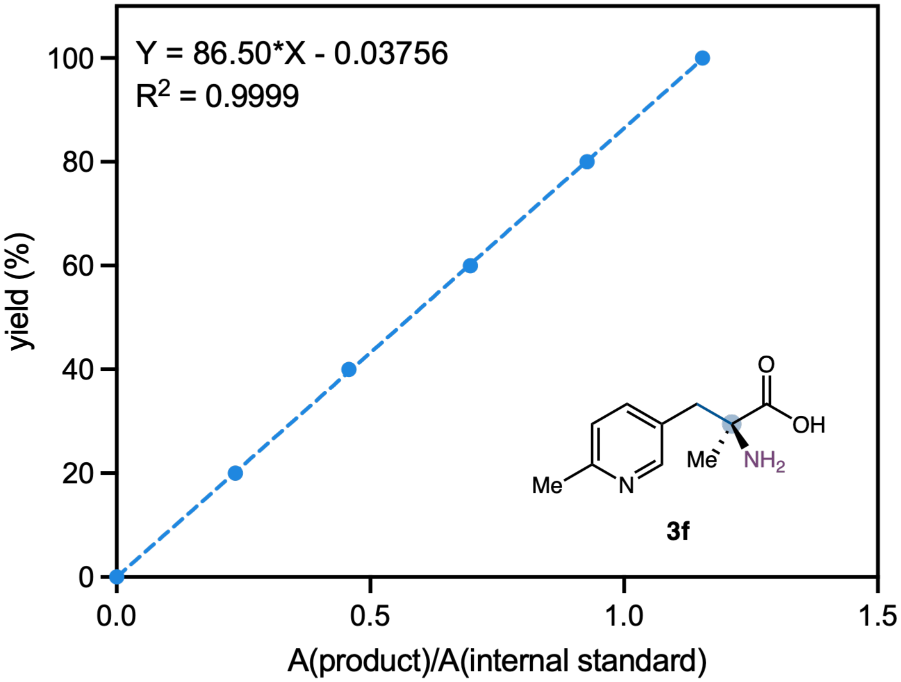

$Y = 86.50*X - 0.03756$
$R^2 = 0.9999$
yield (%)
100
80
60
40
20
0
0.0
0.5
1.0
1.5
A(product)/A(internal standard)
Me
N
O
OH
Me
$NH_2$
**3f**

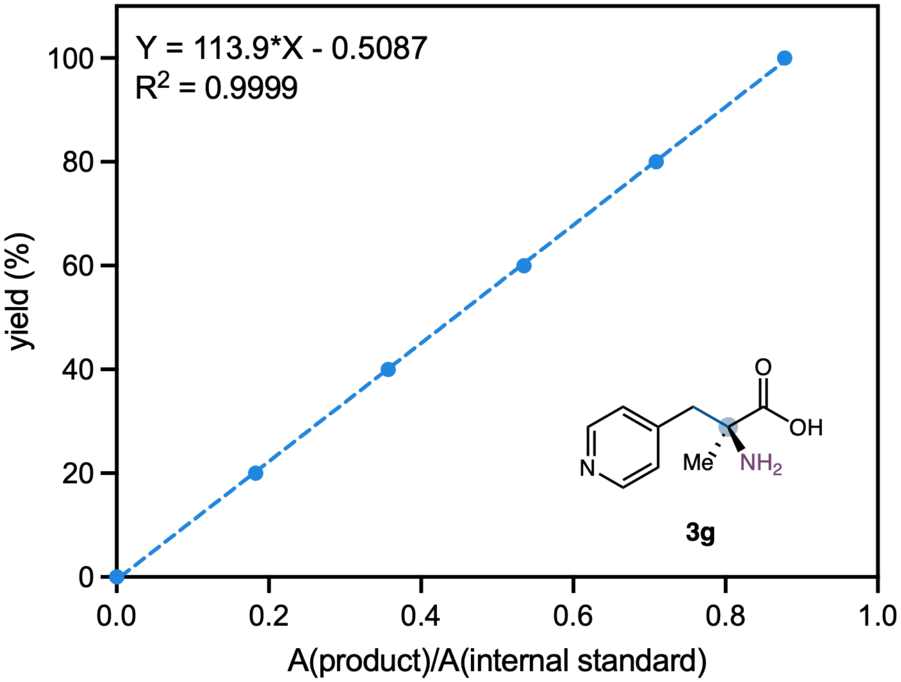

Y = 113.9*X - 0.5087
$R^2$ = 0.9999
yield (%)
100
80
60
40
20
0
0.0
0.2
0.4
0.6
0.8
1.0
A(product)/A(internal standard)
O
OH
N
Me
$NH_2$
3g


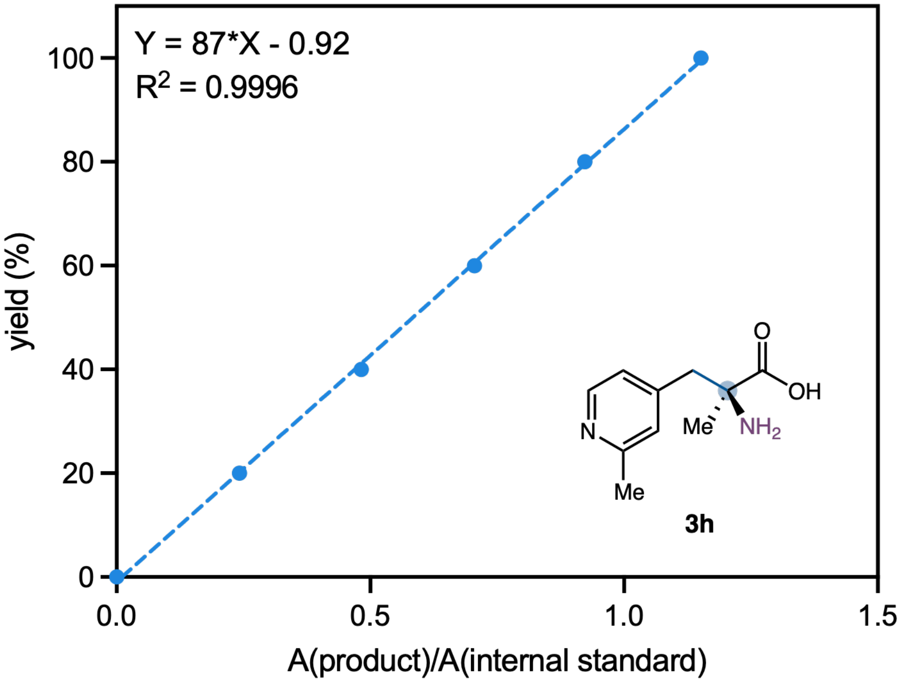

Y = 87*X - 0.92
$R^2$ = 0.9996
yield (%)
100
80
60
40
20
0
0.0
0.5
1.0
1.5
A(product)/A(internal standard)
O
OH
N
Me
$NH_2$
Me
3h

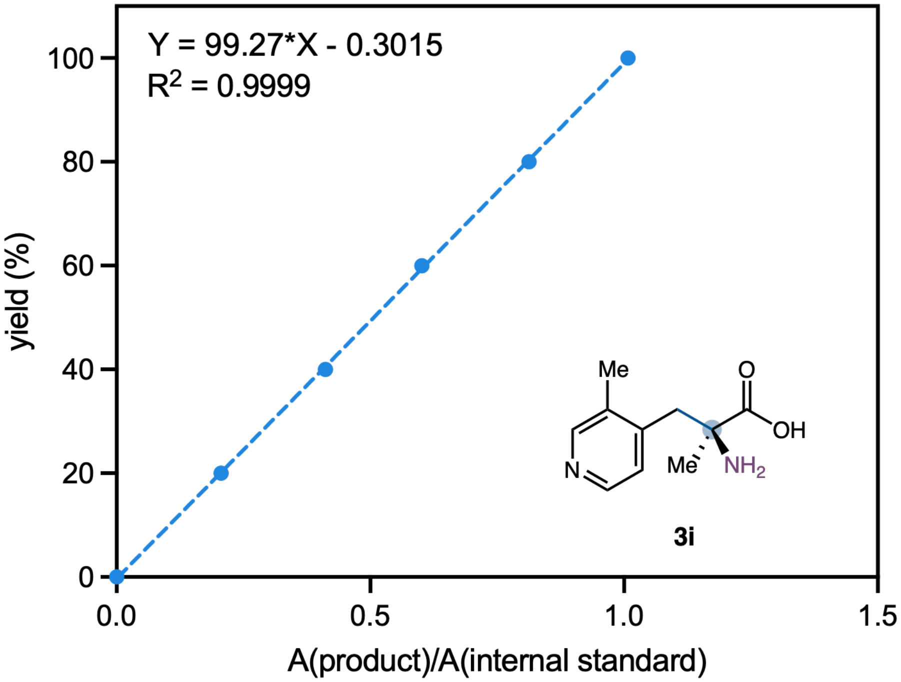

$Y = 99.27*X - 0.3015$
$R^2 = 0.9999$
yield (%)
100
80
60
40
20
0
0.0
0.5
1.0
1.5
A(product)/A(internal standard)
Me
N
O
OH
Me
$NH_2$
**3i**


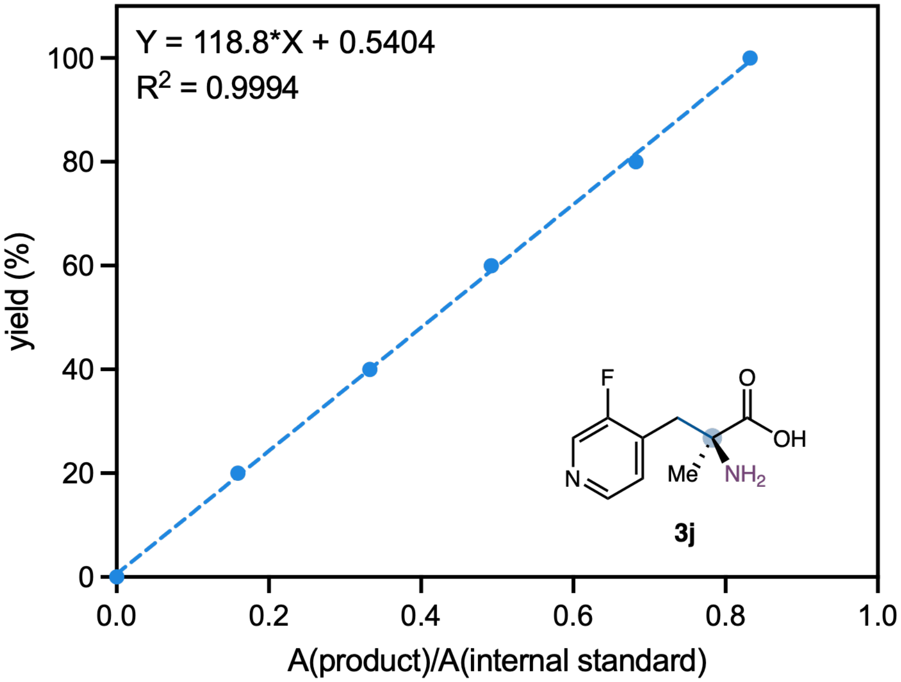

$Y = 118.8*X + 0.5404$
$R^2 = 0.9994$
yield (%)
100
80
60
40
20
0
0.0
0.2
0.4
0.6
0.8
1.0
A(product)/A(internal standard)
F
N
O
OH
Me
$NH_2$
**3j**

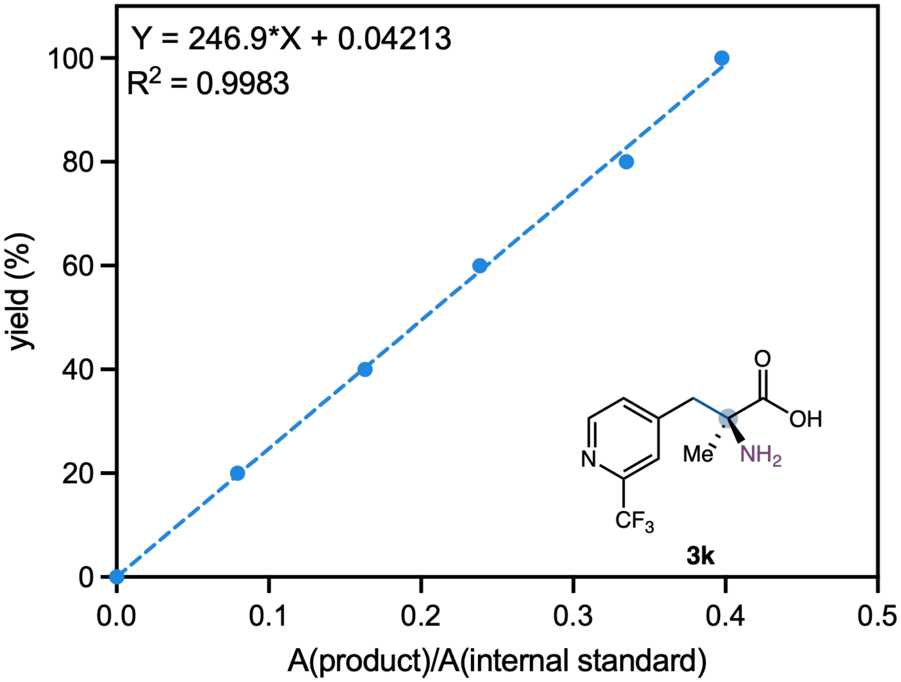

$Y = 246.9*X + 0.04213$
$R^2 = 0.9983$
yield (%)
100
80
60
40
20
0
0.0
0.1
0.2
0.3
0.4
0.5
A(product)/A(internal standard)
O
OH
Me
$NH_2$
N
$CF_3$
**3k**


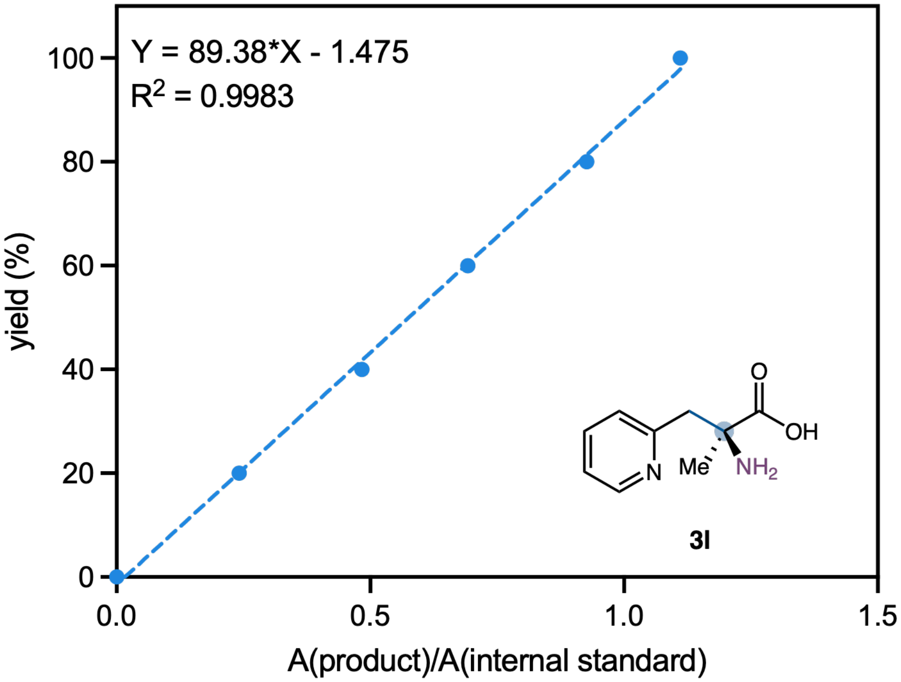

$Y = 89.38*X - 1.475$
$R^2 = 0.9983$
yield (%)
100
80
60
40
20
0
0.0
0.5
1.0
1.5
A(product)/A(internal standard)
O
OH
Me
$NH_2$
N
**3l**

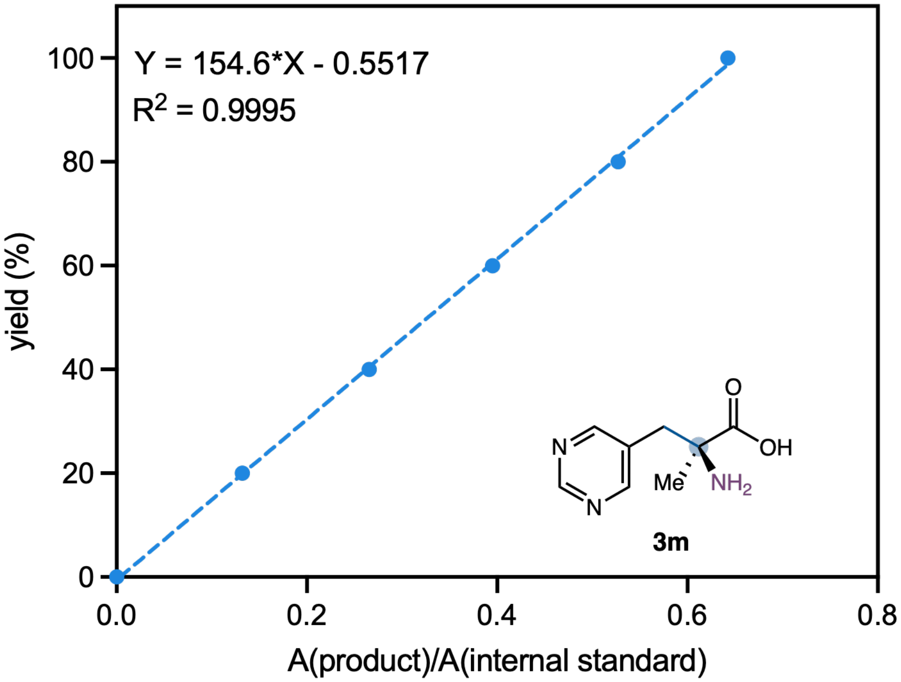

$Y = 154.6*X - 0.5517$
$R^2 = 0.9995$
yield (%)
100
80
60
40
20
0
0.0
0.2
0.4
0.6
0.8
A(product)/A(internal standard)
N
N
O
OH
Me
$NH_2$
**3m**


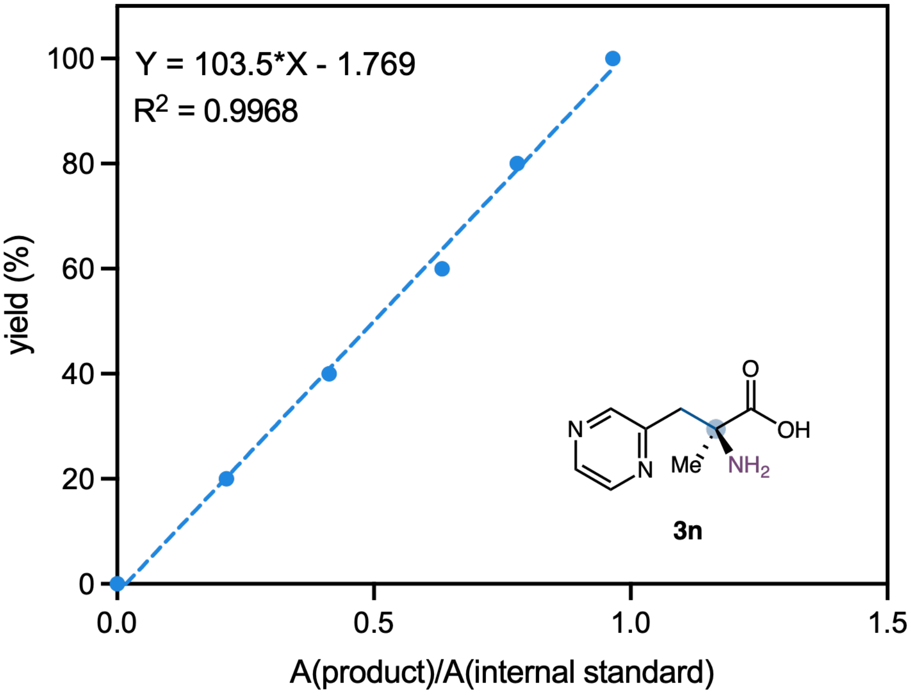

$Y = 103.5*X - 1.769$
$R^2 = 0.9968$
yield (%)
100
80
60
40
20
0
0.0
0.5
1.0
1.5
A(product)/A(internal standard)
N
N
O
OH
Me
$NH_2$
**3n**

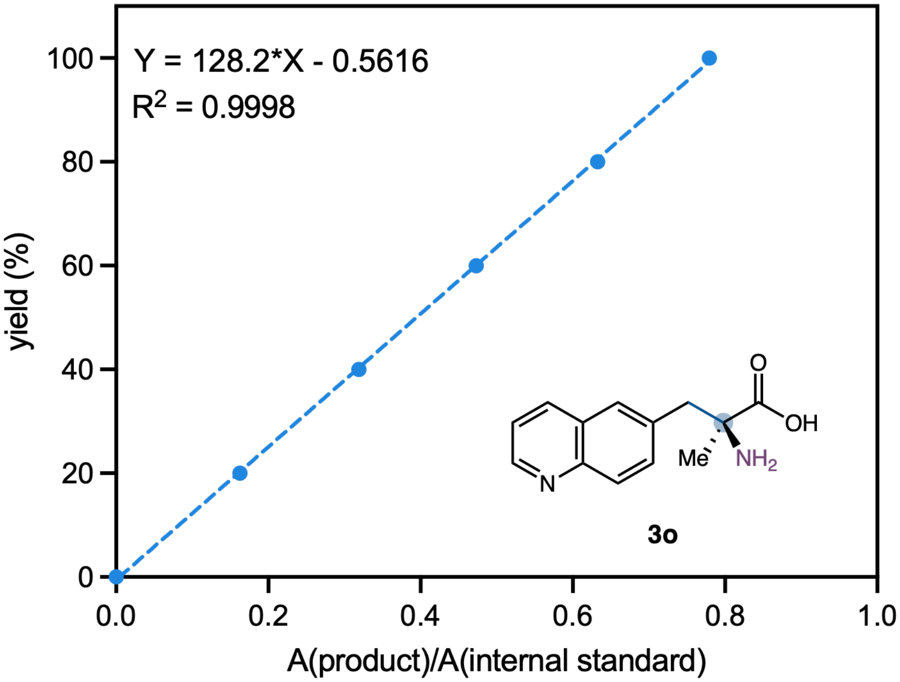

$Y = 128.2*X - 0.5616$
$R^2 = 0.9998$
yield (%)
100
80
60
40
20
0
0.0
0.2
0.4
0.6
0.8
1.0
A(product)/A(internal standard)
N
O
OH
Me
$NH_2$
**3o**


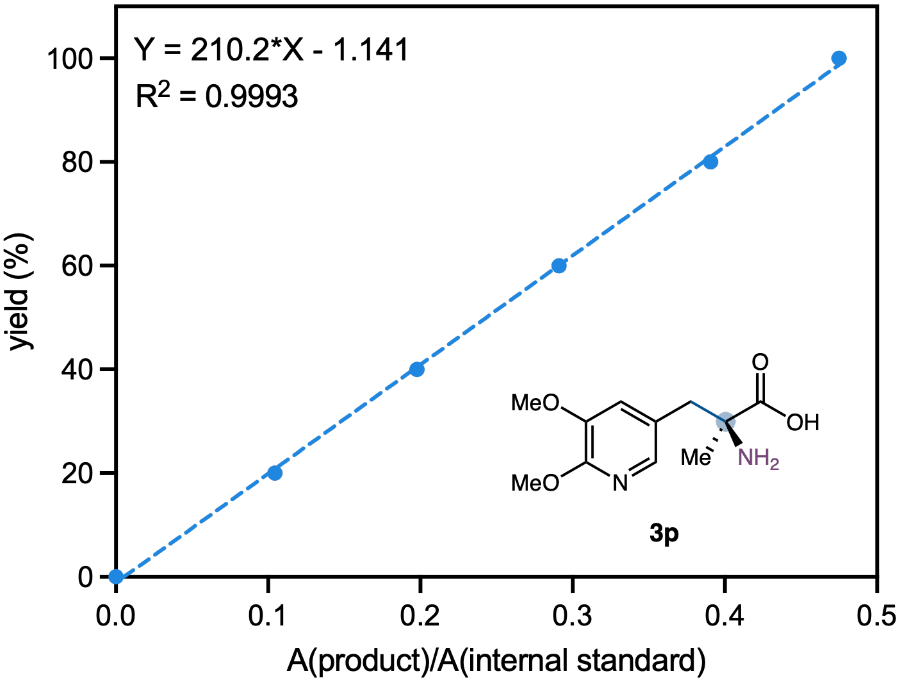

$Y = 210.2*X - 1.141$
$R^2 = 0.9993$
yield (%)
100
80
60
40
20
0
0.0
0.1
0.2
0.3
0.4
0.5
A(product)/A(internal standard)
MeO
MeO
N
O
OH
Me
$NH_2$
**3p**

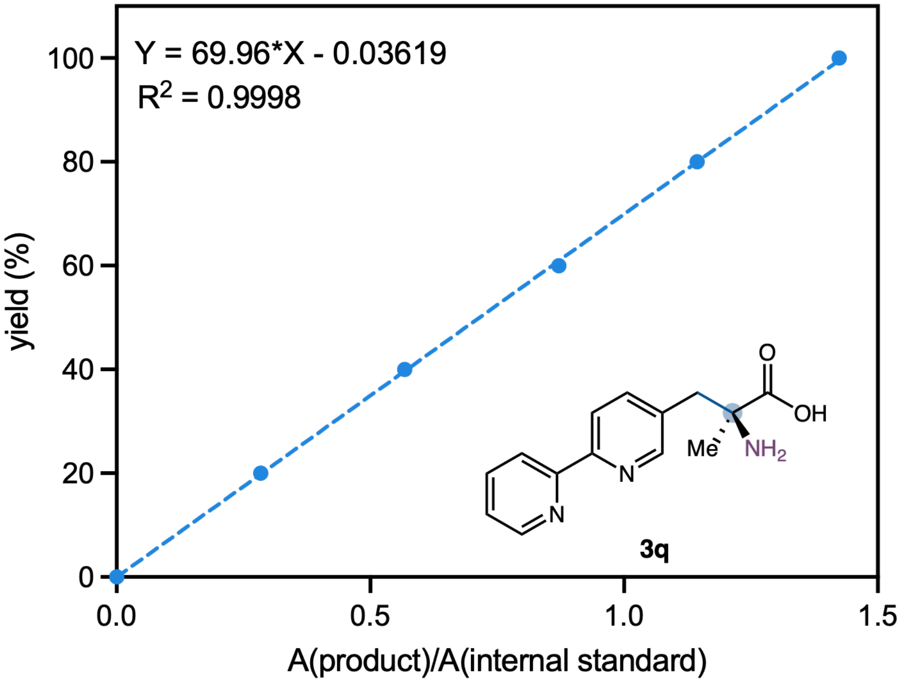

$Y = 69.96*X - 0.03619$
$R^2 = 0.9998$
yield (%)
0
20
40
60
80
100
0.0
0.5
1.0
1.5
A(product)/A(internal standard)
O
OH
Me
$NH_2$
N
N
**3q**


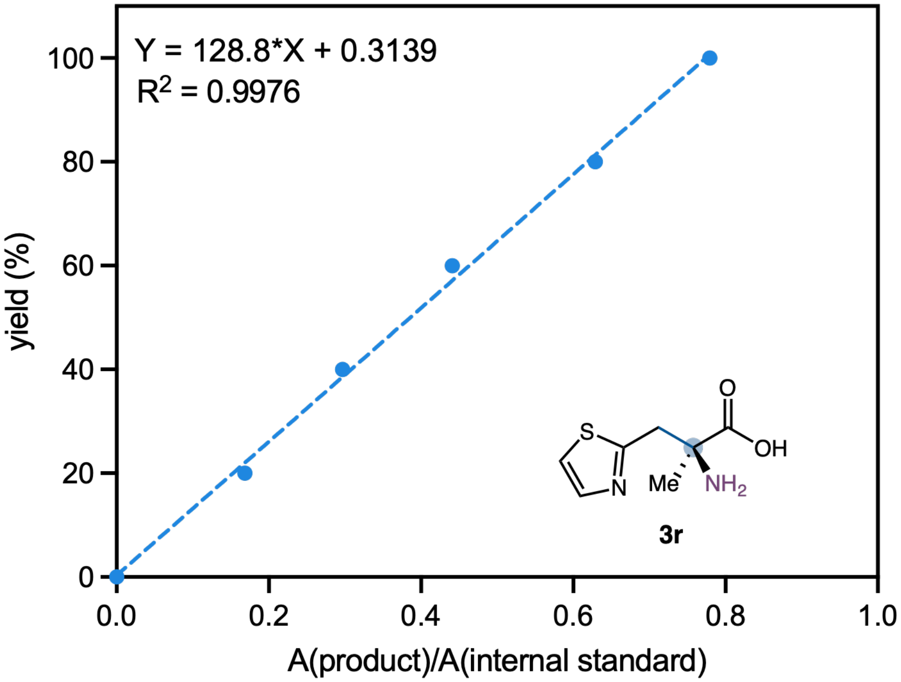

$Y = 128.8*X + 0.3139$
$R^2 = 0.9976$
yield (%)
0
20
40
60
80
100
0.0
0.2
0.4
0.6
0.8
1.0
A(product)/A(internal standard)
O
OH
Me
$NH_2$
S
N
**3r**

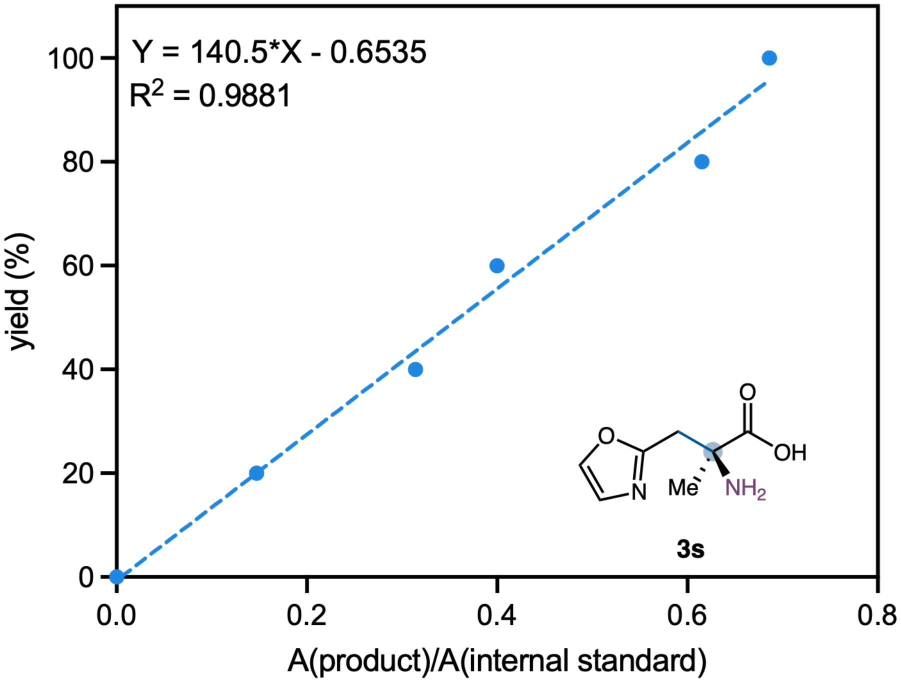

$Y = 140.5*X - 0.6535$
$R^2 = 0.9881$
yield (%)
100
80
60
40
20
0
0.0
0.2
0.4
0.6
0.8
A(product)/A(internal standard)
O
N
Me
$NH_2$
O
OH
**3s**


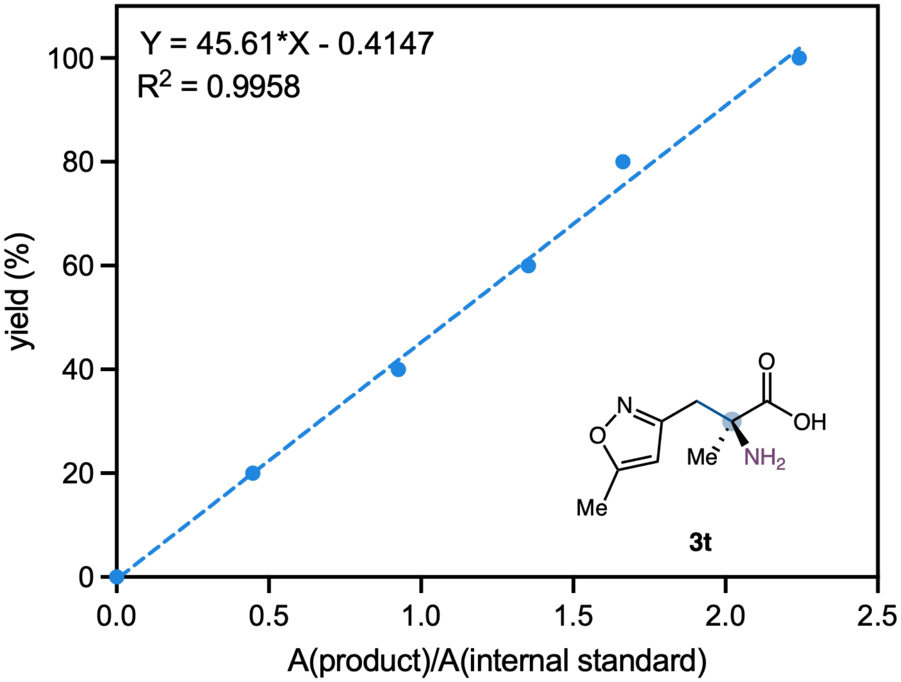

$Y = 45.61*X - 0.4147$
$R^2 = 0.9958$
yield (%)
100
80
60
40
20
0
0.0
0.5
1.0
1.5
2.0
2.5
A(product)/A(internal standard)
N
O
Me
Me
$NH_2$
O
OH
**3t**

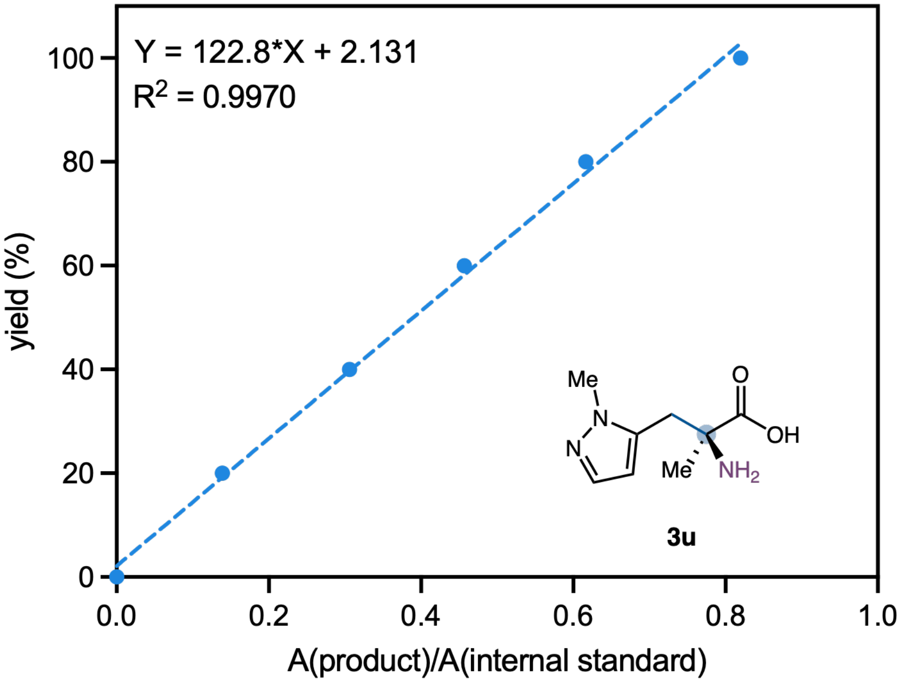

Y = 122.8*X + 2.131
$R^2$ = 0.9970
yield (%)
100
80
60
40
20
0
0.0
0.2
0.4
0.6
0.8
1.0
A(product)/A(internal standard)
Me
N
N
O
OH
Me
$NH_2$
3u

### XI. HPLC traces for enantiomeric ratio determination and Fmoc–OSu derivatization

#### (*S*)-2-Amino-3-(6-chloropyridin-3-yl)-2-methylpropanoic acid (3a)

HPLC analysis of the authentic compounds (*rac*)-**3a**:

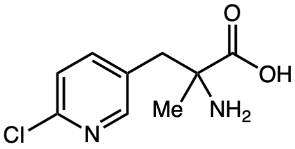


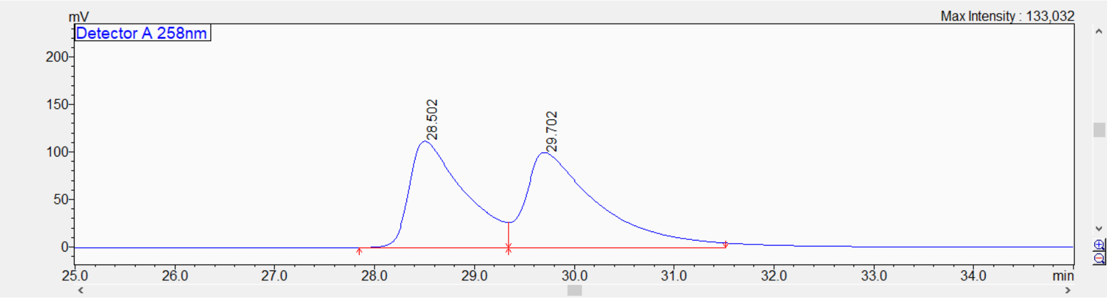


| Peak# | Height | Ret. Time | Area | Area% |
|---|---|---|---|---|
| 1 | 112230 | 28.502 | 4318705 | 46.048 |
| 2 | 100376 | 29.702 | 5059918 | 53.952 |
| Total | 212605 | | 9378623 | 100.000 |

HPLC analysis of enantioenriched (*S*)-**3a** obtained with $\textit{Tm}\text{TA}^{\text{Het}}$: >99:1 e.r.

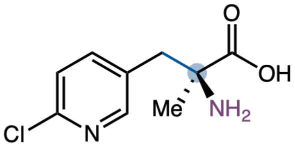


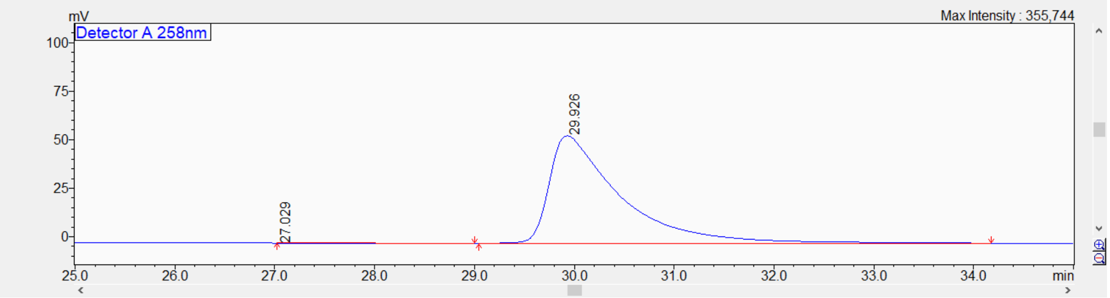


| Peak# | Height | Ret. Time | Area | Area% |
|---|---|---|---|---|
| 1 | -13 | 27.029 | 2136 | 0.079 |
| 2 | 55226 | 29.926 | 2708422 | 99.921 |
| Total | 55213 | | 2710558 | 100.000 |

### (*S*)-2-Amino-2-methyl-3-(pyridin-3-yl)propanoic acid (3b)

HPLC analysis of the authentic compounds **(*rac*)-3b**:

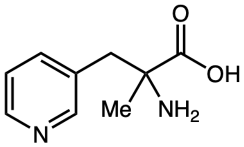


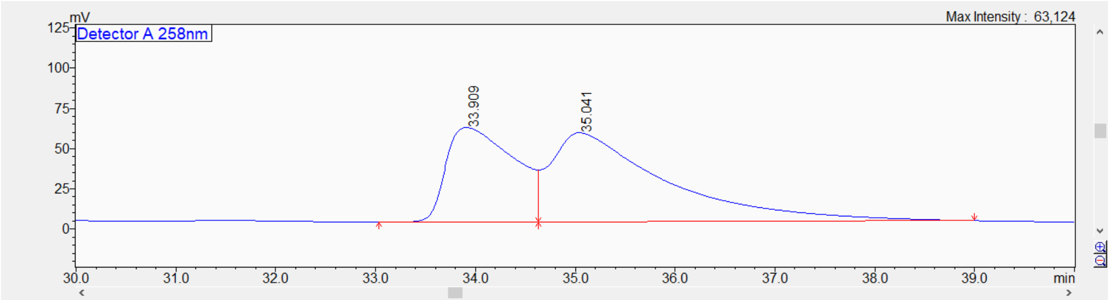


| Peak# | Height | Ret. Time | Area | Area% |
| --- | --- | --- | --- | --- |
| 1 | 58653 | 33.909 | 2788835 | 38.721 |
| 2 | 55263 | 35.041 | 4413592 | 61.279 |
| Total | 113916 | | 7202427 | 100.000 |

HPLC analysis of enantioenriched **(*S*)-3b** obtained with $\textit{Tm}\text{TA}^{\text{Het}}$: >99:1 e.r.

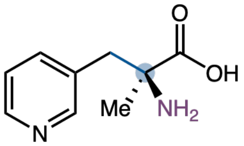


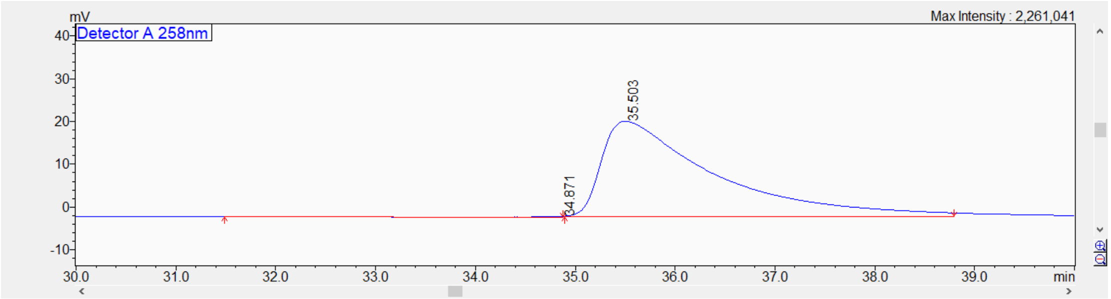


| Peak# | Height | Ret. Time | Area | Area% |
| --- | --- | --- | --- | --- |
| 1 | 221 | 34.871 | 9875 | 0.560 |
| 2 | 22359 | 35.503 | 1754820 | 99.440 |
| Total | 22580 | | 1764695 | 100.000 |

### (*S*)-2- Amino -3-(6-methoxypyridin-3-yl)-2-methylpropanoic acid (3c)

HPLC analysis of the authentic compounds **(*rac*)-3c**:

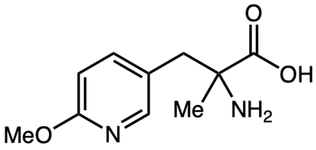


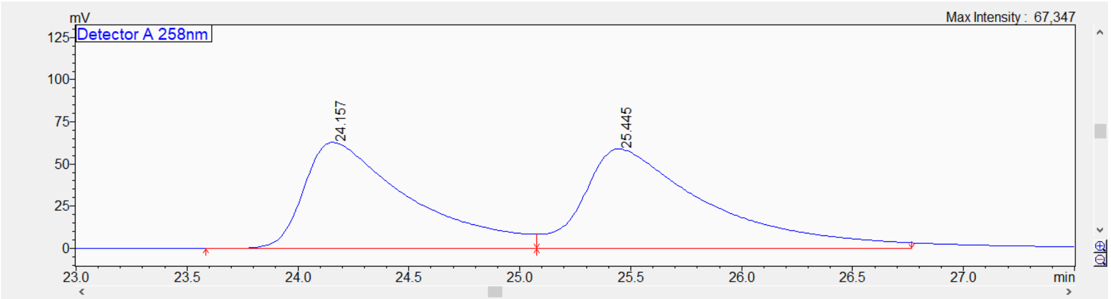


| Peak# | Height | Ret. Time | Area | Area% |
| --- | --- | --- | --- | --- |
| 1 | 62998 | 24.157 | 2092353 | 47.583 |
| 2 | 59001 | 25.445 | 2304931 | 52.417 |
| Total | 121999 | | 4397284 | 100.000 |

HPLC analysis of enantioenriched **(*S*)-3c** obtained with $\textit{Tm}TA^{Het}$: >99:1 e.r.

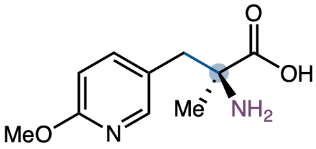


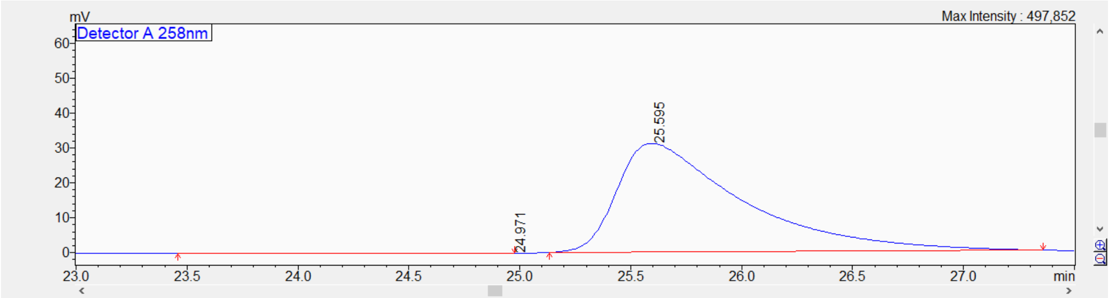


| Peak# | Height | Ret. Time | Area | Area% |
| --- | --- | --- | --- | --- |
| 1 | 22 | 24.971 | 440 | 0.036 |
| 2 | 31142 | 25.595 | 1223422 | 99.964 |
| Total | 31163 | | 1223862 | 100.000 |

### **(*S*)-2- Amino -2-methyl-3-(2-methylpyridin-3-yl)propanoic acid (3d)**

HPLC analysis of the authentic compounds **(*rac*)-3d**:

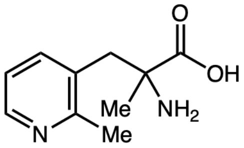


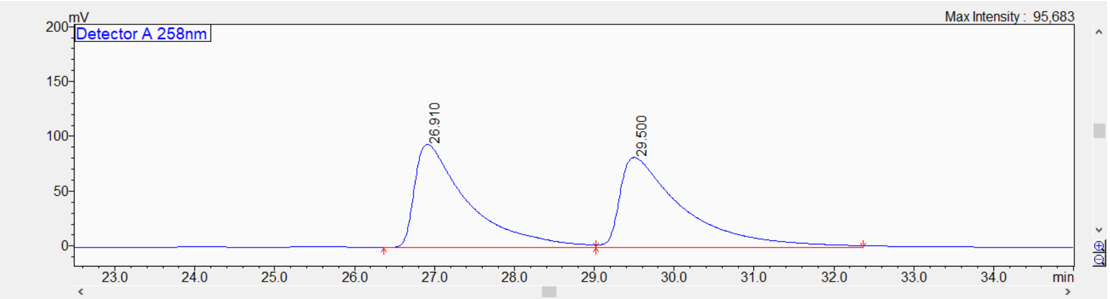


| Peak# | Height | Ret. Time | Area | Area% |
| --- | --- | --- | --- | --- |
| 1 | 94280 | 26.910 | 4400918 | 49.092 |
| 2 | 82206 | 29.500 | 4563746 | 50.908 |
| Total | 176486 | | 8964664 | 100.000 |

HPLC analysis of enantioenriched **(*S*)-3d** obtained with $\textit{Tm}\text{TA}^{\text{Het}}$: 97:3 e.r.

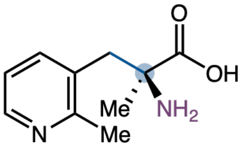


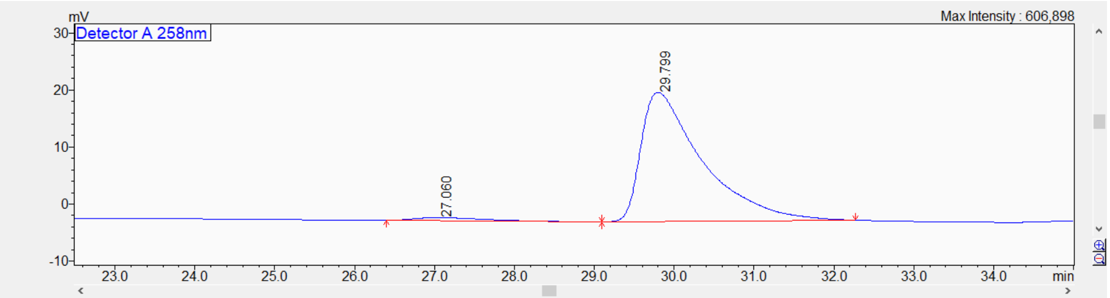


| Peak# | Height | Ret. Time | Area | Area% |
| --- | --- | --- | --- | --- |
| 1 | 574 | 27.060 | 34824 | 2.807 |
| 2 | 22625 | 29.799 | 1205977 | 97.193 |
| Total | 23199 | | 1240800 | 100.000 |

### (*S*)-2- Amino -2-methyl-3-(5-methylpyridin-3-yl)propanoic acid (3e)

HPLC analysis of the authentic compounds **(*rac*)-3e**:

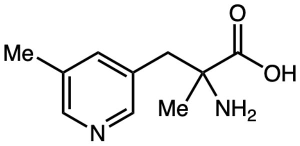


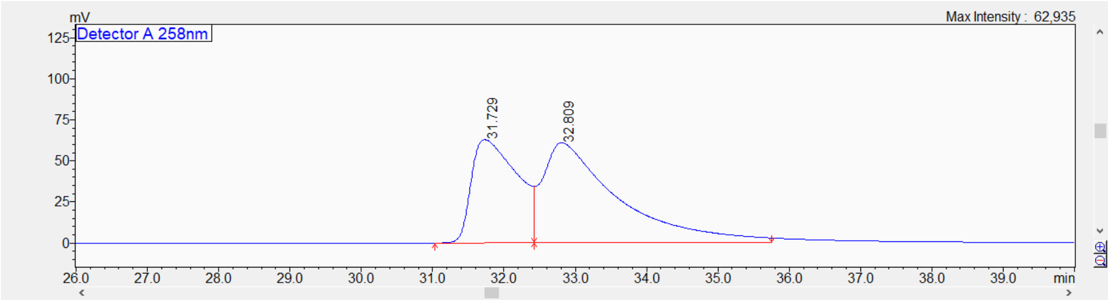


| Peak# | Height | Ret. Time | Area | Area% |
| --- | --- | --- | --- | --- |
| 1 | 62900 | 31.729 | 2822766 | 38.584 |
| 2 | 61050 | 32.809 | 4493115 | 61.416 |
| Total | 123950 | | 7315881 | 100.000 |

HPLC analysis of enantioenriched **(*S*)-3e** obtained with $\textit{Tm}\text{TA}^{\text{Het}}$: >99:1 e.r.

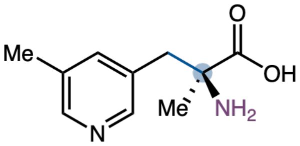


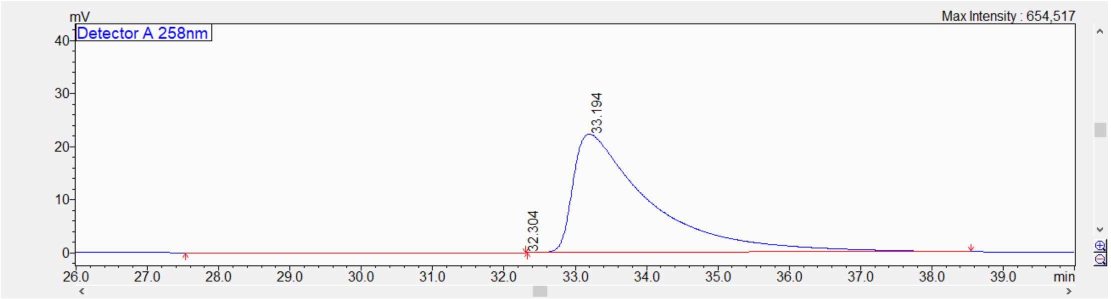


| Peak# | Height | Ret. Time | Area | Area% |
| --- | --- | --- | --- | --- |
| 1 | 87 | 32.304 | 3146 | 0.189 |
| 2 | 22297 | 33.194 | 1659336 | 99.811 |
| Total | 22384 | | 1662482 | 100.000 |

### (*S*)-2- Amino -2-methyl-3-(6-methylpyridin-3-yl)propanoic acid (3f)

HPLC analysis of the authentic compounds **(*rac*)-3f**:

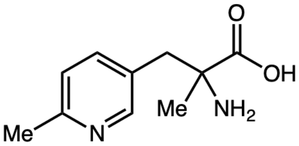


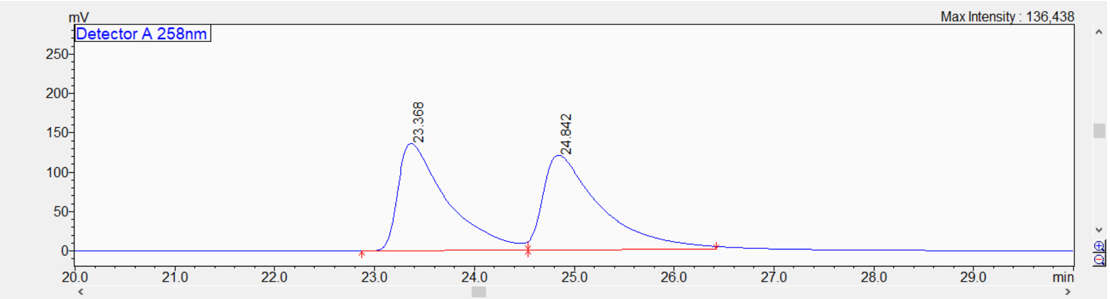


| Peak# | Height | Ret. Time | Area | Area% |
| --- | --- | --- | --- | --- |
| 1 | 136332 | 23.368 | 4698763 | 49.285 |
| 2 | 120523 | 24.842 | 4835086 | 50.715 |
| Total | 256855 | | 9533850 | 100.000 |

HPLC analysis of enantioenriched **(*S*)-3f** obtained with $\textit{Tm}\text{TA}^{\text{Het}}$: >99:1 e.r.

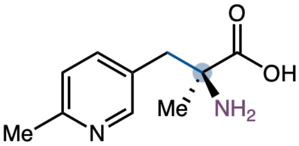


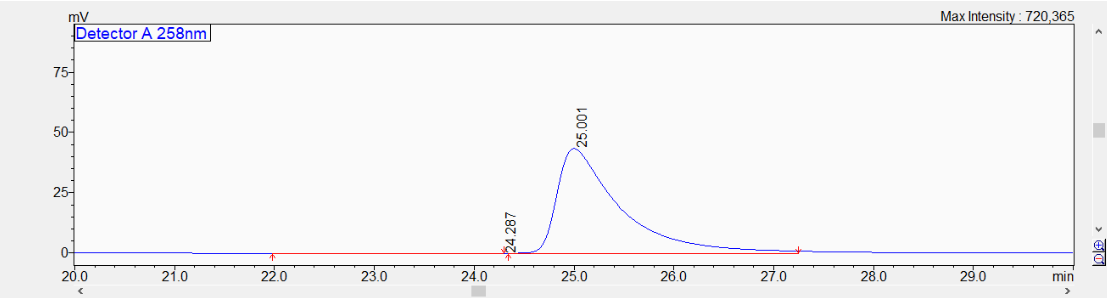


| Peak# | Height | Ret. Time | Area | Area% |
| --- | --- | --- | --- | --- |
| 1 | 166 | 24.287 | 9331 | 0.487 |
| 2 | 43409 | 25.001 | 1904921 | 99.513 |
| Total | 43576 | | 1914252 | 100.000 |

#### (*S*)-2- Amino -2-methyl-3-(pyridin-4-yl)propanoic acid (3g)

HPLC analysis of the authentic compounds **(*rac*)-3g**:

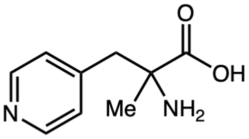


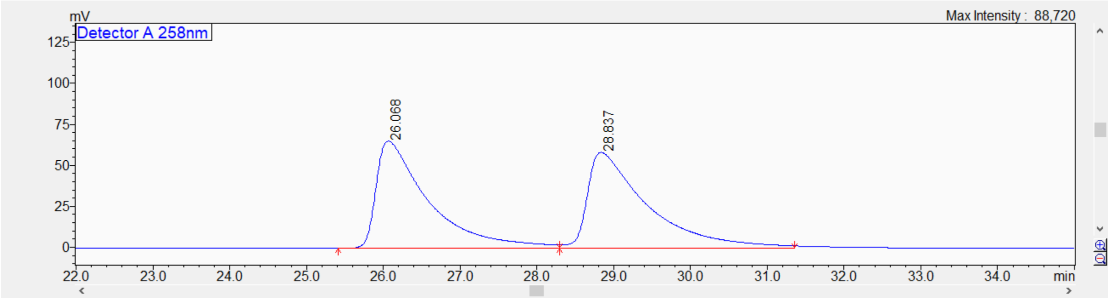


| Peak# | Height | Ret. Time | Area | Area% |
|---|---|---|---|---|
| 1 | 65473 | 26.068 | 3120416 | 49.255 |
| 2 | 58689 | 28.837 | 3214803 | 50.745 |
| Total | 124162 | | 6335220 | 100.000 |

HPLC analysis of enantioenriched **(*S*)-3g** obtained with $\textit{Tm}\text{TA}^{\text{Het}}$: >99:1 e.r.

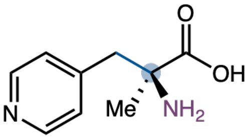


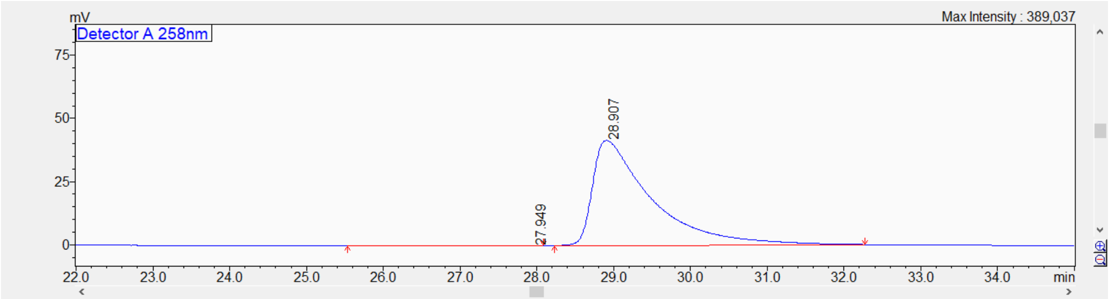


| Peak# | Height | Ret. Time | Area | Area% |
|---|---|---|---|---|
| 1 | 113 | 27.949 | 4531 | 0.206 |
| 2 | 41501 | 28.907 | 2195057 | 99.794 |
| Total | 41613 | | 2199587 | 100.000 |

#### **(*S*)-2- Amino -2-methyl-3-(2-methylpyridin-4-yl)propanoic acid (3h)**

HPLC analysis of the authentic compounds **(*rac*)-3h**:

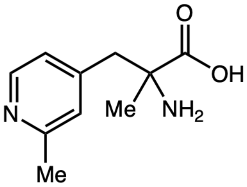


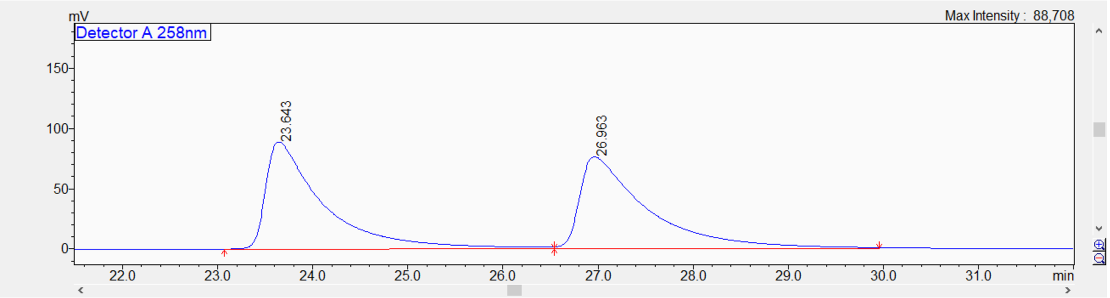


| Peak# | Height | Ret. Time | Area | Area% |
| --- | --- | --- | --- | --- |
| 1 | 88768 | 23.643 | 3772157 | 49.743 |
| 2 | 76344 | 26.963 | 3811064 | 50.257 |
| Total | 165112 | | 7583221 | 100.000 |

HPLC analysis of enantioenriched **(*S*)-3h** obtained with $\textit{Tm}TA^{Het}$: >99:1 e.r.

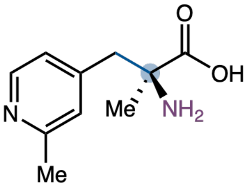


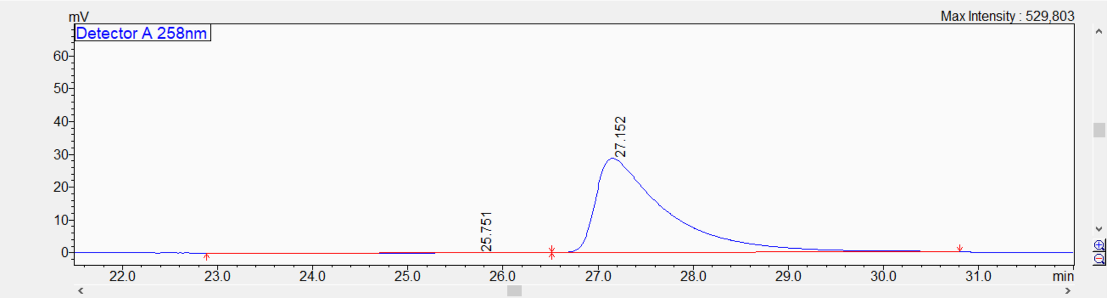


| Peak# | Height | Ret. Time | Area | Area% |
| --- | --- | --- | --- | --- |
| 1 | 167 | 25.751 | 1023 | 0.069 |
| 2 | 28738 | 27.152 | 1489794 | 99.931 |
| Total | 28905 | | 1490817 | 100.000 |

#### **(*S*)-2- Amino -2-methyl-3-(3-methylpyridin-4-yl)propanoic acid (3i)**

HPLC analysis of the authentic compounds **(*rac*)-3i**:

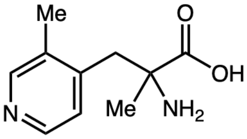


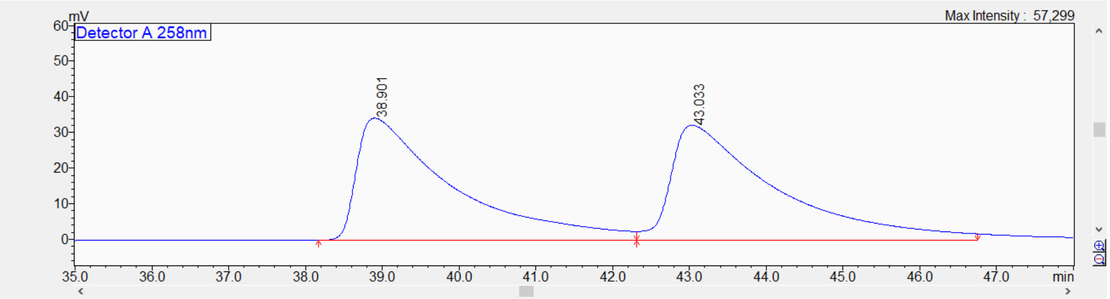


| Peak# | Height | Ret. Time | Area | Area% |
|---|---|---|---|---|
| 1 | 34242 | 38.901 | 2961119 | 49.207 |
| 2 | 32236 | 43.033 | 3056593 | 50.793 |
| Total | 66478 | | 6017712 | 100.000 |

HPLC analysis of enantioenriched **(*S*)-3i** obtained with $\textit{Tm}\text{TA}^{\text{Het}}$: >99:1 e.r.

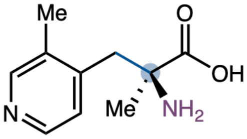


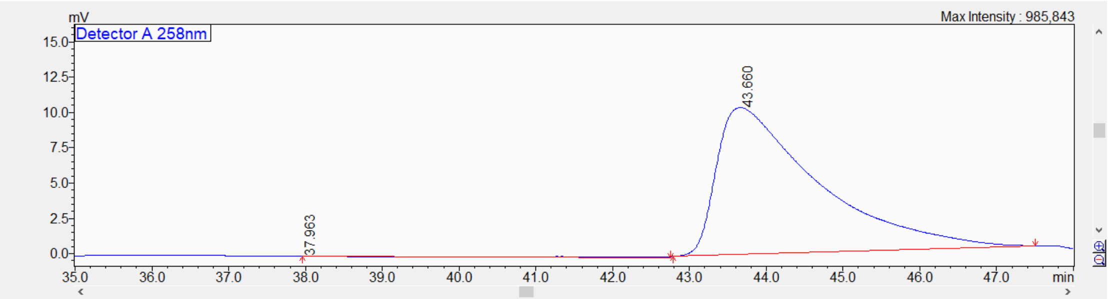


| Peak# | Height | Ret. Time | Area | Area% |
|---|---|---|---|---|
| 1 | -17 | 37.963 | 4135 | 0.433 |
| 2 | 10407 | 43.660 | 951648 | 99.567 |
| Total | 10390 | | 955783 | 100.000 |

#### (*S*)-2- Amino -3-(3-fluoropyridin-4-yl)-2-methylpropanoic acid (3j)

HPLC analysis of the authentic compounds **(*rac*)-3j**:

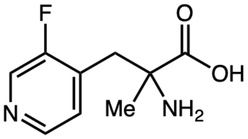


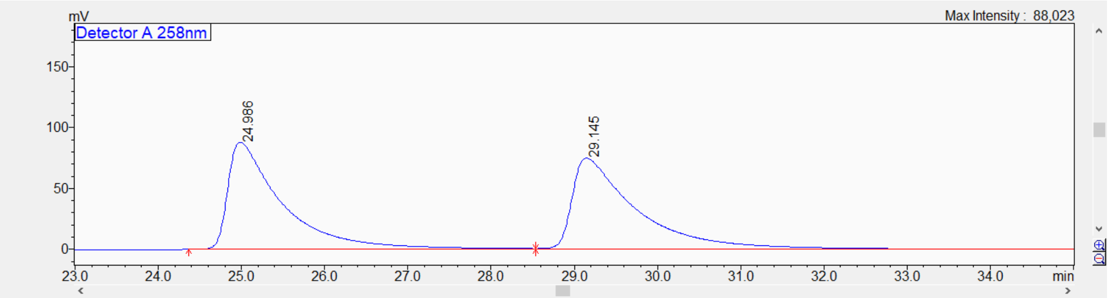


| Peak# | Height | Ret. Time | Area | Area% |
| --- | --- | --- | --- | --- |
| 1 | 88103 | 24.986 | 4035463 | 49.720 |
| 2 | 75033 | 29.145 | 4080882 | 50.280 |
| Total | 163136 | | 8116346 | 100.000 |

HPLC analysis of enantioenriched **(*S*)-3j** obtained with $\textit{Tm}TA^{Het}$: >99:1 e.r.

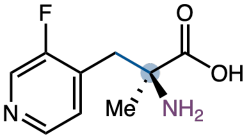


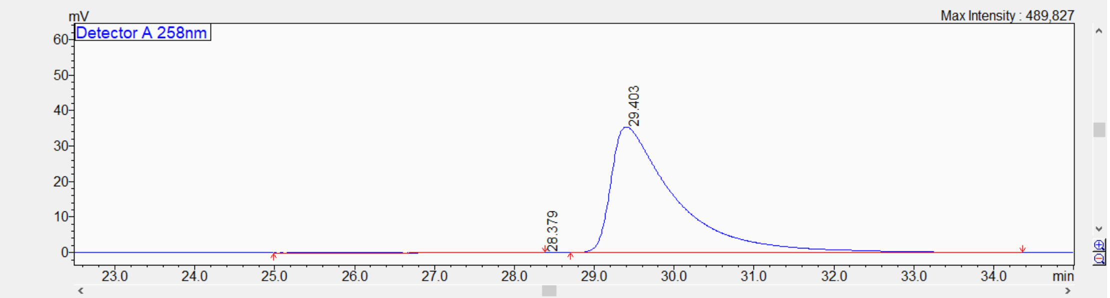


| Peak# | Height | Ret. Time | Area | Area% |
| --- | --- | --- | --- | --- |
| 1 | 0 | 28.379 | 103 | 0.005 |
| 2 | 35428 | 29.403 | 1978910 | 99.995 |
| Total | 35428 | | 1979013 | 100.000 |

### (*S*)-2- Amino -2-methyl-3-(2-(trifluoromethyl)pyridin-4-yl)propanoic acid (3k)

HPLC analysis of the authentic compounds **(*rac*)-3k**:

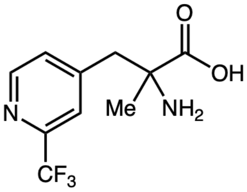


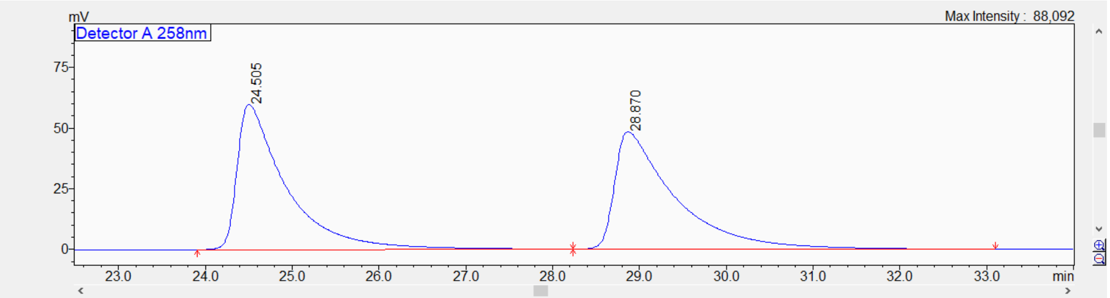


| Peak# | Height | Ret. Time | Area | Area% |
| --- | --- | --- | --- | --- |
| 1 | 59752 | 24.505 | 2371581 | 50.071 |
| 2 | 48466 | 28.870 | 2364819 | 49.929 |
| Total | 108218 | | 4736400 | 100.000 |

HPLC analysis of enantioenriched **(*S*)-3k** obtained with $\textit{Tm}\text{TA}^{\text{Het}}$: >99:1 e.r.

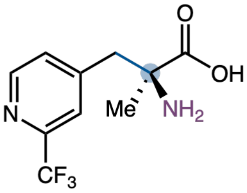


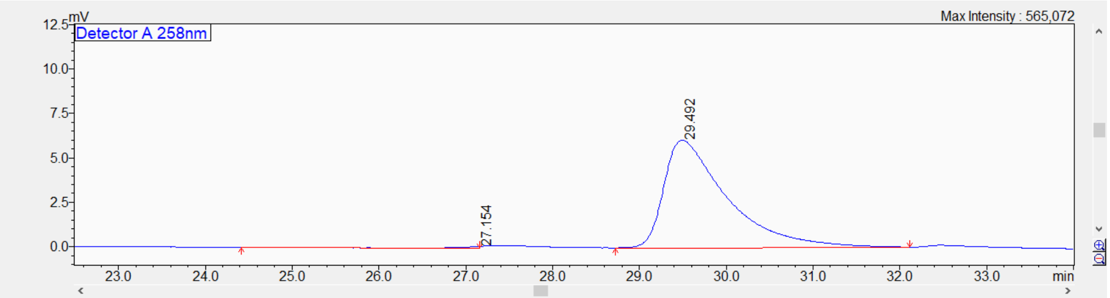


| Peak# | Height | Ret. Time | Area | Area% |
| --- | --- | --- | --- | --- |
| 1 | 92 | 27.154 | 1194 | 0.390 |
| 2 | 6051 | 29.492 | 305174 | 99.610 |
| Total | 6144 | | 306368 | 100.000 |

#### (*S*)-2- Amino -2-methyl-3-(pyridin-2-yl)propanoic acid (3l)

HPLC analysis of the authentic compounds **(*rac*)-3l**:

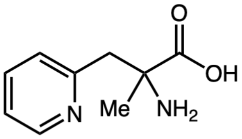


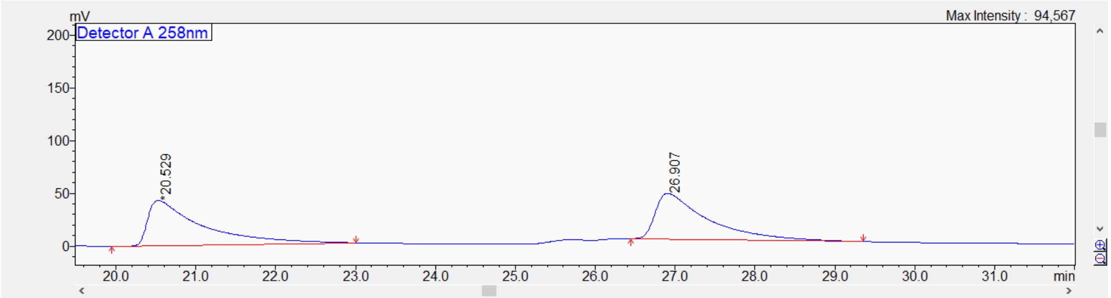


| Peak# | Height | Ret. Time | Area | Area% |
| --- | --- | --- | --- | --- |
| 1 | 42720 | 20.529 | 2005848 | 50.610 |
| 2 | 43281 | 26.907 | 1957482 | 49.390 |
| Total | 86001 | | 3963330 | 100.000 |

HPLC analysis of enantioenriched **(*S*)-3l** obtained with $\textit{Tm}TA^{Het}$: >99:1 e.r.

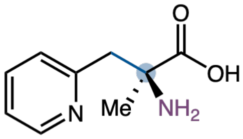


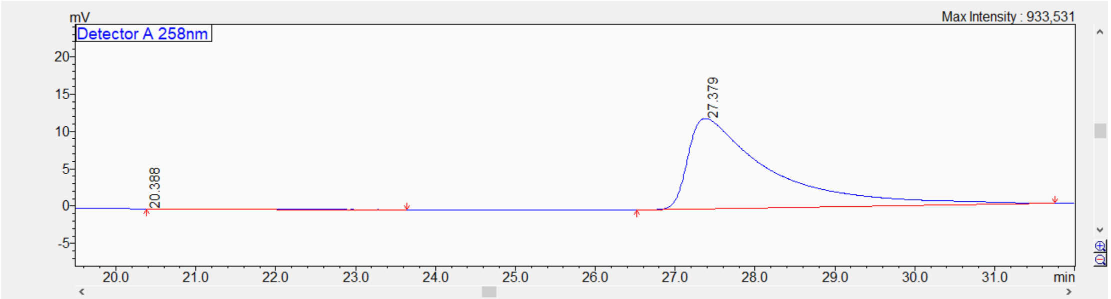


| Peak# | Height | Ret. Time | Area | Area% |
| --- | --- | --- | --- | --- |
| 1 | 7 | 20.388 | 4587 | 0.529 |
| 2 | 12081 | 27.379 | 861858 | 99.471 |
| Total | 12088 | | 866445 | 100.000 |

#### (*S*)-2- Amino -2-methyl-3-(pyrimidin-5-yl)propanoic acid (3m)

HPLC analysis of the authentic compounds **(*rac*)-3m**:

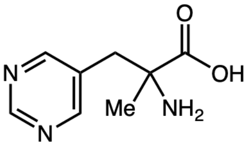


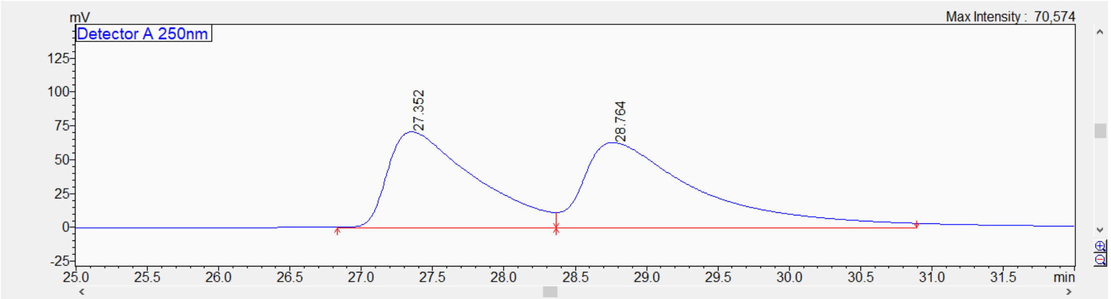


| Peak# | Height | Ret. Time | Area | Area% |
| --- | --- | --- | --- | --- |
| 1 | 70793 | 27.352 | 3008623 | 46.096 |
| 2 | 62833 | 28.764 | 3518220 | 53.904 |
| Total | 133625 | | 6526843 | 100.000 |

HPLC analysis of enantioenriched **(*S*)-3m** obtained with $\textit{Tm}\text{TA}^{\text{Het}}$: >99:1 e.r.

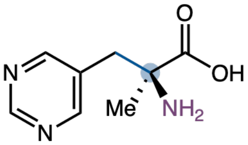


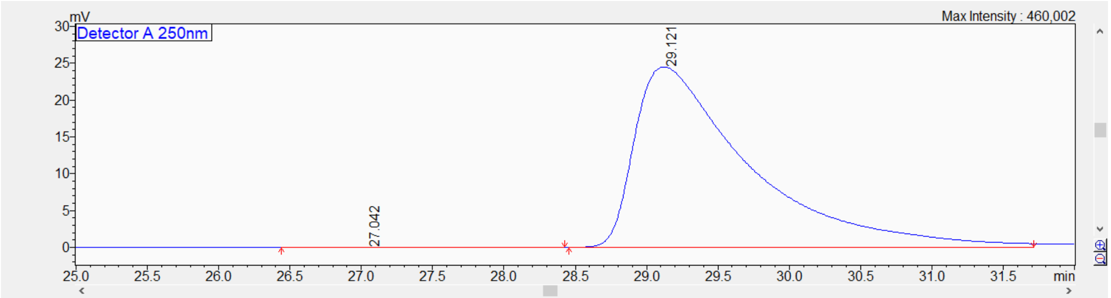


| Peak# | Height | Ret. Time | Area | Area% |
| --- | --- | --- | --- | --- |
| 1 | 53 | 27.042 | 2259 | 0.164 |
| 2 | 24502 | 29.121 | 1373889 | 99.836 |
| Total | 24555 | | 1376148 | 100.000 |

### (*S*)-2-Amino-2-methyl-3-(pyrazin-2-yl)propanoic acid (3n)

HPLC analysis of the authentic compounds **(*rac*)-3n**:

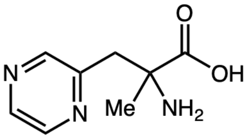


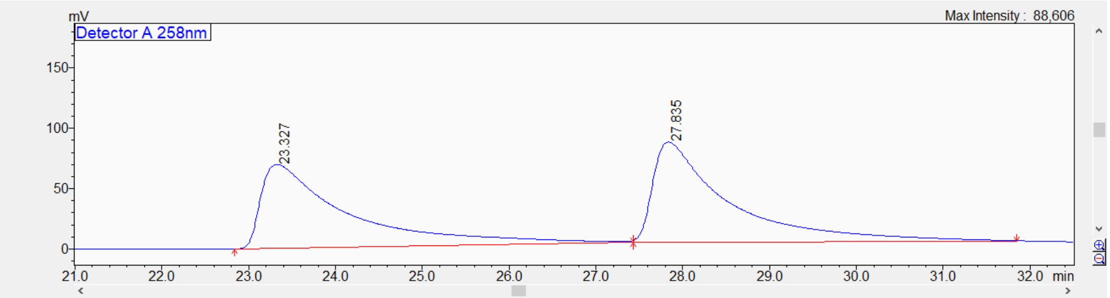


| Peak# | Height | Ret. Time | Area | Area% |
| --- | --- | --- | --- | --- |
| 1 | 69797 | 23.327 | 4884335 | 48.811 |
| 2 | 83204 | 27.835 | 5122190 | 51.189 |
| Total | 153001 | | 10006525 | 100.000 |

HPLC analysis of enantioenriched **(*S*)-3n** obtained with $\mathit{Tm}\mathrm{TA}^{\mathrm{Het}}$: >99:1 e.r.

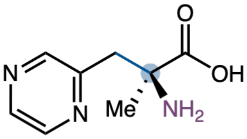


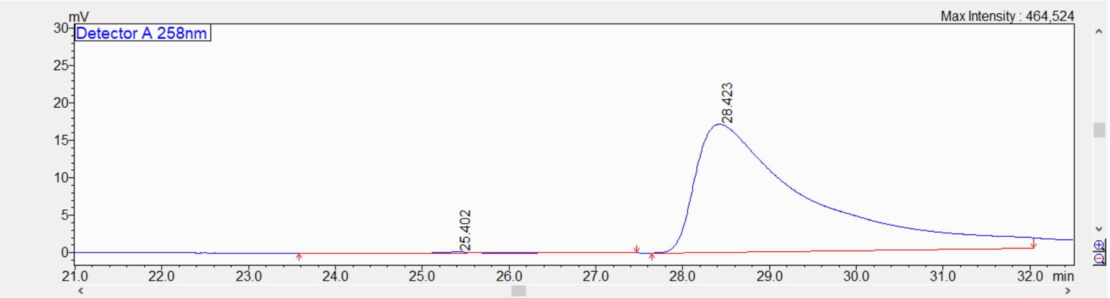


| Peak# | Height | Ret. Time | Area | Area% |
| --- | --- | --- | --- | --- |
| 1 | 150 | 25.402 | 4952 | 0.321 |
| 2 | 17107 | 28.423 | 1537377 | 99.679 |
| Total | 17257 | | 1542329 | 100.000 |

### **(*S*)-2-Amino-2-methyl-3-(quinolin-6-yl)propanoic acid (3o)**:

Fmoc derivatization and HPLC analysis were used to determine the e.r. of **3o**.

Fmoc derivatization of the authentic compounds (*rac*)-**3o**:

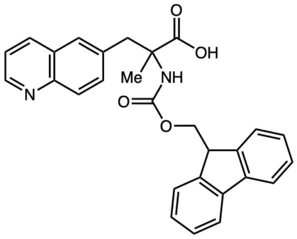


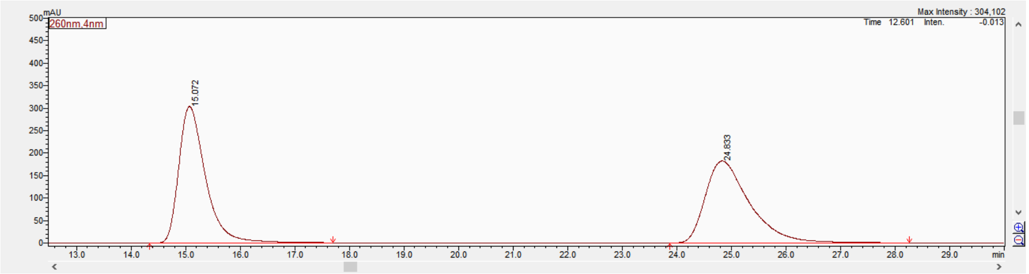


| Peak# | Ret. Time | Area | Area% |
| --- | --- | --- | --- |
| 1 | 15.072 | 10319975 | 50.099 |
| 2 | 24.833 | 10279177 | 49.901 |
| Total | | 20599151 | 100.000 |

Fmoc derivatization of enantioenriched (*S*)-**3o** obtained with $\textit{Tm}\text{TA}^{\text{Het}}$: >99:1 e.r.

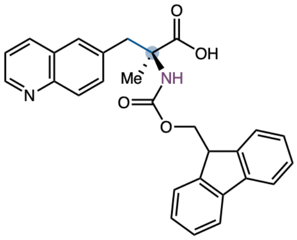


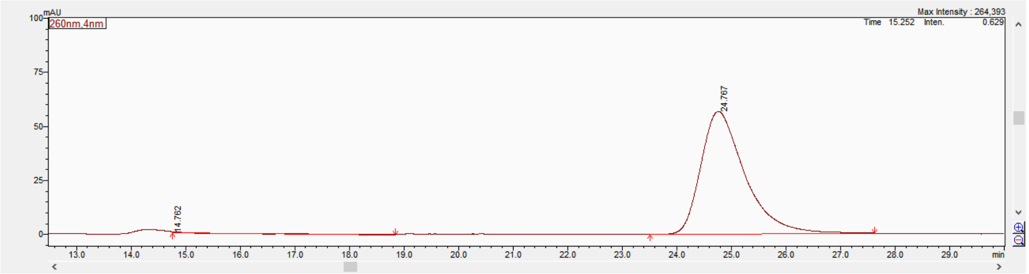


| Peak# | Ret. Time | Area | Area% |
| --- | --- | --- | --- |
| 1 | 14.762 | 4146 | 0.131 |
| 2 | 24.767 | 3156511 | 99.869 |
| Total | | 3160657 | 100.000 |

### (*S*)-2-Amino-3-(5,6-dimethoxypyridin-3-yl)-2-methylpropanoic acid (3p)

Fmoc derivatization and HPLC analysis were used to determine the e.r. of **3p**.

Fmoc derivatization of the authentic compounds **(*rac*)-3p**:

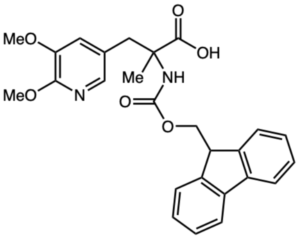


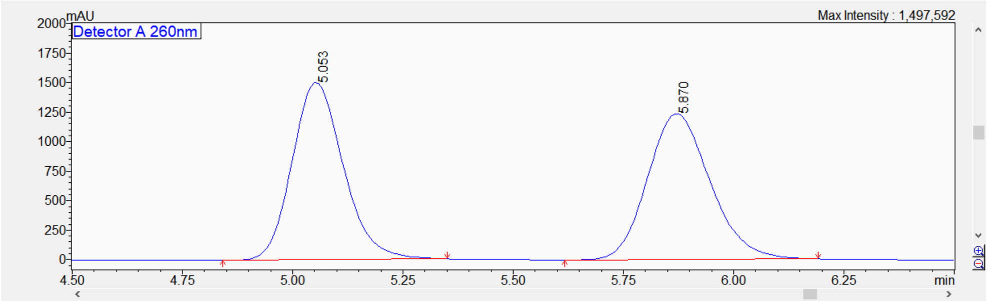


| Peak# | Ret. Time | Area | Height | Area% |
| --- | --- | --- | --- | --- |
| 1 | 5.053 | 12097307 | 1496951 | 49.830 |
| 2 | 5.870 | 12180076 | 1231462 | 50.170 |
| Total | | 24277383 | 2728413 | 100.000 |

Fmoc derivatization of enantioenriched (*S*)-**3p** obtained with $\textit{Tm}\text{TA}^{\text{Het}}$: >99:1 e.r.

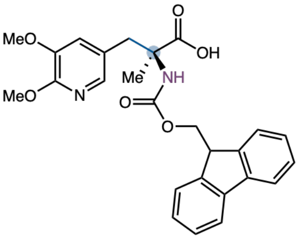


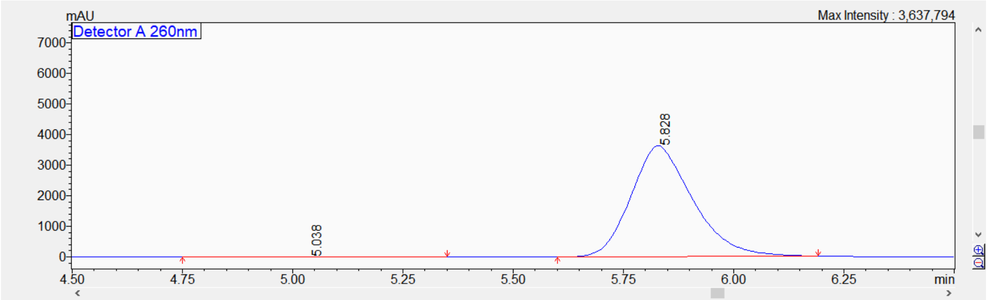


| Peak# | Ret. Time | Area | Height | Area% |
| --- | --- | --- | --- | --- |
| 1 | 5.038 | 9101 | 1106 | 0.026 |
| 2 | 5.828 | 35286486 | 3629301 | 99.974 |
| Total | | 35295587 | 3630406 | 100.000 |

#### (*S*)-3-([2,2'-Bipyridin]-5-yl)-2-amino-2-methylpropanoic acid (3q)

Fmoc derivatization and HPLC analysis were used to determine the e.r. of **3q**.

Fmoc derivatization of the authentic compounds **(*rac*)-3q**:

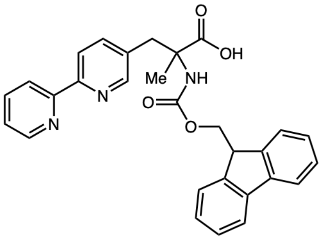


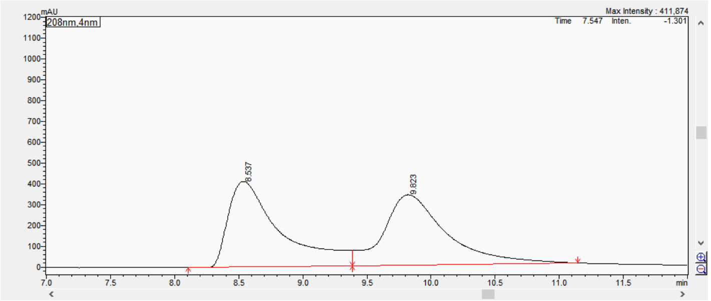


| Peak# | Ret. Time | Area | Area% |
| --- | --- | --- | --- |
| 1 | 8.537 | 11534998 | 50.248 |
| 2 | 9.823 | 11421036 | 49.752 |
| Total | | 22956034 | 100.000 |

Fmoc derivatization of enantioenriched (*S*)-**3q** obtained with *Tm*$TA^{Het}$: >99:1 e.r.

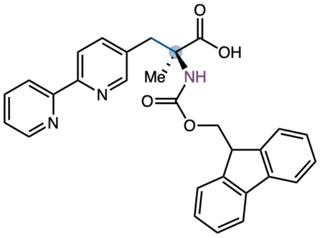


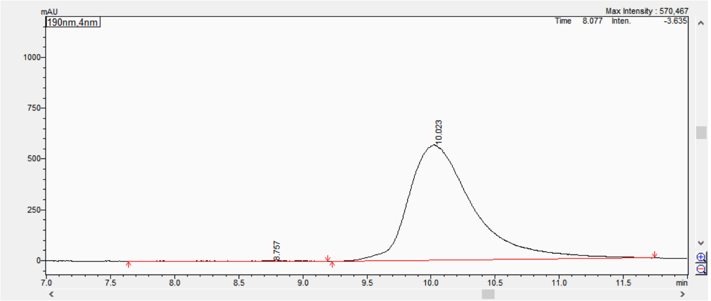


| Peak# | Ret. Time | Area | Area% |
| --- | --- | --- | --- |
| 1 | 8.757 | 40889 | 0.207 |
| 2 | 10.023 | 19688446 | 99.793 |
| Total | | 19729335 | 100.000 |

### (*S*)-2-Amino-2-methyl-3-(thiazol-2-yl)propanoic acid (3r)

Fmoc derivatization and HPLC analysis were used to determine the e.r. of **3r**.

Fmoc derivatization of the authentic compounds **(*rac*)-3r**:

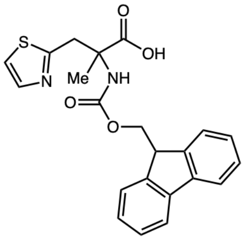


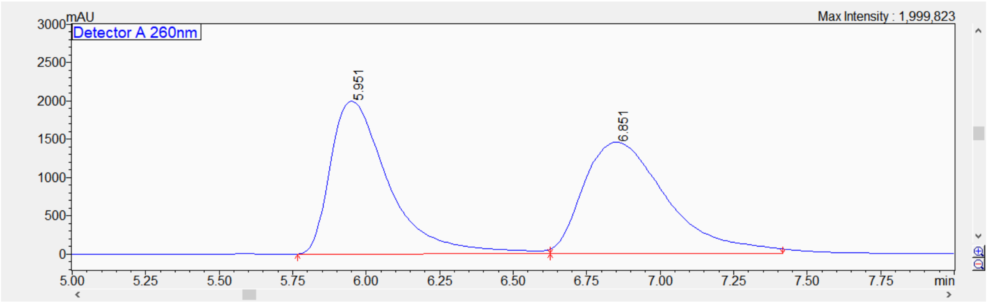


| Peak# | Ret. Time | Area | Height | Area% |
| --- | --- | --- | --- | --- |
| 1 | 5.951 | 27597022 | 1994689 | 49.091 |
| 2 | 6.851 | 28618787 | 1451783 | 50.909 |
| Total | | 56215809 | 3446472 | 100.000 |

Fmoc derivatization of enantioenriched (*S*)-**3r** obtained with $\textit{Tm}TA^{Het}$: >99:1 e.r.

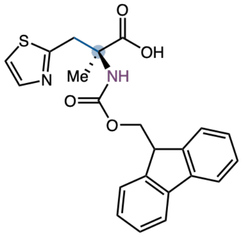


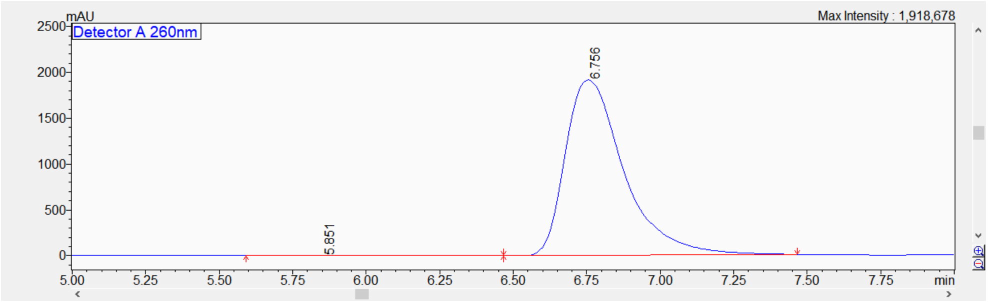


| Peak# | Ret. Time | Area | Height | Area% |
| --- | --- | --- | --- | --- |
| 1 | 5.851 | 21046 | 3889 | 0.079 |
| 2 | 6.756 | 26551288 | 1914533 | 99.921 |
| Total | | 26572334 | 1918422 | 100.000 |

### (*S*)-2-Amino-2-methyl-3-(oxazol-2-yl)propanoic acid (3s)

Fmoc derivatization and HPLC analysis were used to determine the e.r. of **3s**.

Fmoc derivatization of the authentic compounds **(*rac*)-3s**:

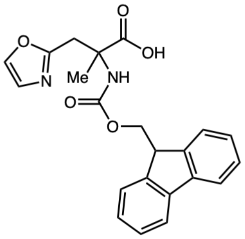


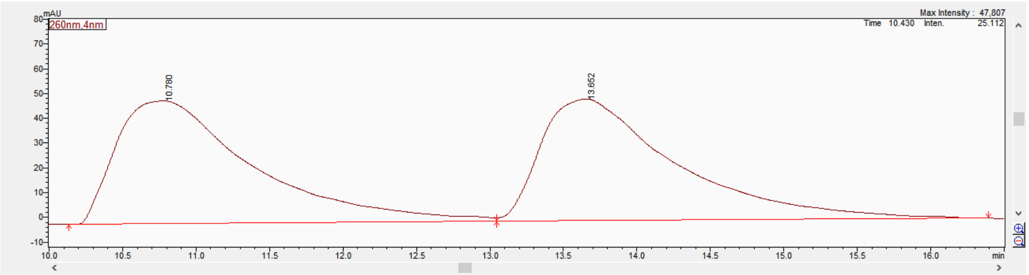


| Peak# | Ret. Time | Area | Area% |
| --- | --- | --- | --- |
| 1 | 10.780 | 3211333 | 50.482 |
| 2 | 13.652 | 3150008 | 49.518 |
| Total | | 6361341 | 100.000 |

Fmoc derivatization of enantioenriched (*S*)-**3s** obtained with $\textit{Tm}\text{TA}^{\text{Het}}$: >99:1 e.r.

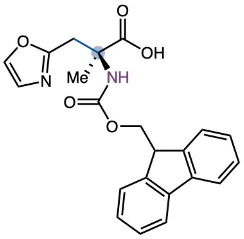


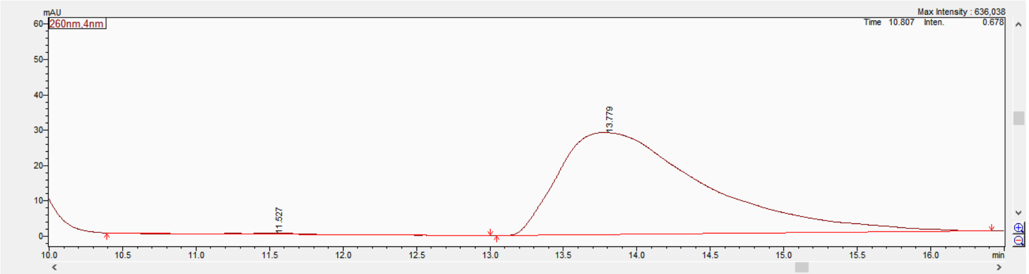


| Peak# | Ret. Time | Area | Area% |
| --- | --- | --- | --- |
| 1 | 11.527 | 7709 | 0.383 |
| 2 | 13.779 | 2005416 | 99.617 |
| Total | | 2013124 | 100.000 |

### (*S*)-2-Amino-2-methyl-3-(5-methylisoxazol-3-yl)propanoic acid (3t)

Fmoc derivatization and HPLC analysis were used to determine the e.r. of **3t**.

Fmoc derivatization of the authentic compounds **(*rac*)-3t**:

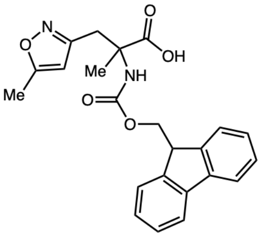


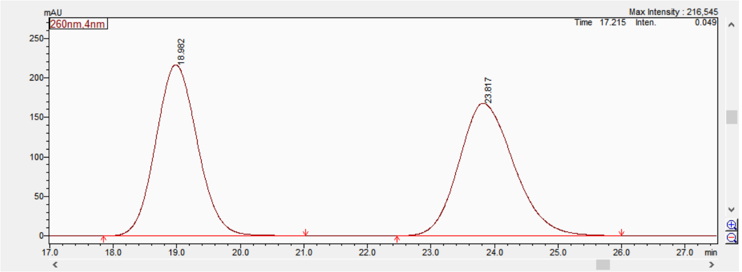


| Peak# | Ret. Time | Area | Area% |
|---|---|---|---|
| 1 | 18.982 | 9857482 | 49.346 |
| 2 | 23.817 | 10118772 | 50.654 |
| Total | | 19976254 | 100.000 |

Fmoc derivatization of enantioenriched (*S*)-**3t** obtained with *Tm*TA$^{Het}$: >99:1 e.r.

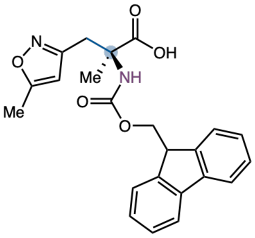


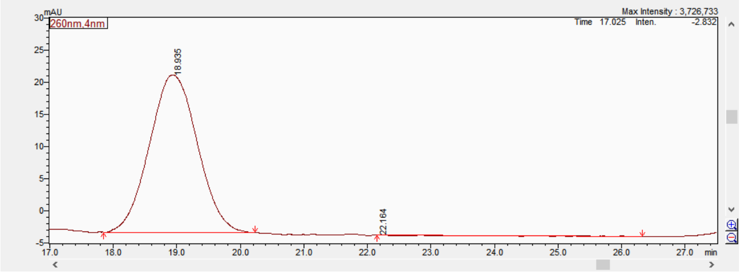


| Peak# | Ret. Time | Area | Area% |
|---|---|---|---|
| 1 | 18.935 | 1288766 | 99.479 |
| 2 | 22.164 | 6744 | 0.521 |
| Total | | 1295510 | 100.000 |

### (*S*)-2-Amino-2-methyl-3-(1-methyl-1H-pyrazol-5-yl)propanoic acid (3u)

Fmoc derivatization and HPLC analysis were used to determine the e.r. of **3u**.

Fmoc derivatization of the authentic compounds **(*rac*)-3u**:

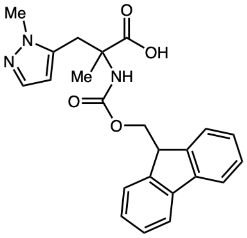


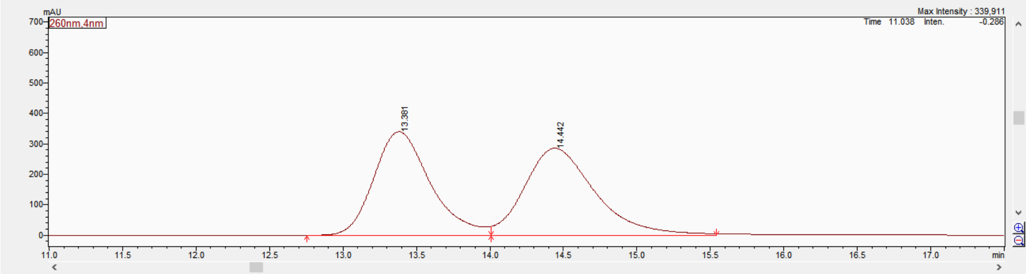


| Peak# | Ret. Time | Area | Area% |
| --- | --- | --- | --- |
| 1 | 13.381 | 9109014 | 48.983 |
| 2 | 14.442 | 9487226 | 51.017 |
| Total | | 18596241 | 100.000 |

Fmoc derivatization of enantioenriched (*S*)-**3r** obtained with *Tm*$TA^{Het}$: >99:1 e.r.

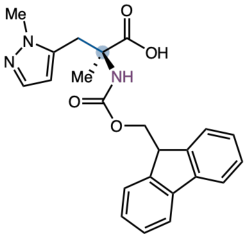


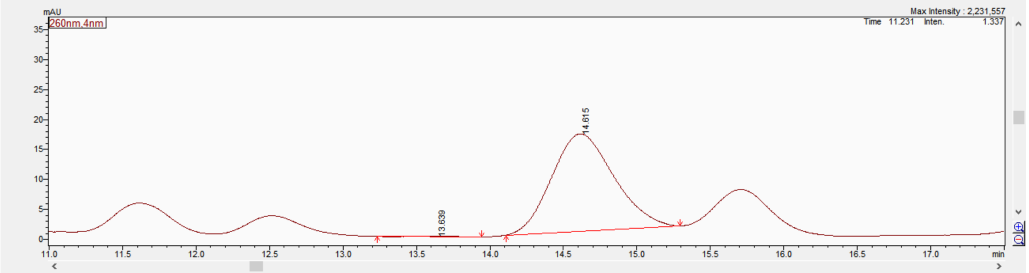


| Peak# | Ret. Time | Area | Area% |
| --- | --- | --- | --- |
| 1 | 13.639 | 2119 | 0.442 |
| 2 | 14.615 | 476819 | 99.558 |
| Total | | 478938 | 100.000 |

### XII. Computational studies

#### Classical Molecular Dynamics Simulations

Classical molecular dynamics (MD) simulations were performed to investigate the preferred substrate binding pose and active site residue–radical intermediate interactions with the pyridylmethyl radical in their near-attack conformations (NACs)[7] prior to the radical addition transition state. Tetrameric *Tm*TA was used for MD simulations. The starting tetrameric structure of wt *Tm*TA was obtained from the Protein Data Bank (PDB ID: 1LW5), whereas the starting tetrameric structure of $\textit{Tm}TA^{Het}$ variant was generated using the AlphaFold 3 Server.[8]

Classical MD simulations were carried out using the pmemd module[9] of the GPU-accelerated Amber 24 software.[10] The Amber ff19SB force field[11] was used in all classical MD simulations. The general Amber force field (gaff2)[12] was used for the PLP cofactor and the radical. Using the Merz-Singh-Kollman scheme,[13] RESP charge fitting[14] on electrostatic potential generated at the B3LYP/6-31G(d) level of theory was performed to generate partial charges at the DFT-computed geometries of PLP cofactor and the radical. Protonation states of enzyme residues were determined using the H++ server.[15] The enzyme was then put into a solvated cuboid box with periodic boundary condition using the OPC3 water model.[16] The minimum distance between the enzyme surface and the edge of the water box was set to 10 Å. Water molecules were treated with the SHAKE algorithm.[17] The system was neutralized by adding $Na^+$ counterions. Long-range electrostatic was calculated using the particle-mesh-Ewald method.[18] Lennard-Jones and electrostatic interaction cut-offs were set to 12 Å.

We first performed a 30,000-step energy minimization with positional restraints for the protein and the substrate by applying a force constant of 500 $kcal·mol^{-1}·Å^{-2}$. Next, the system was gradually heated from 0 K to 300 K in 200 ps, which was followed by an equilibration using the isothermal–isobaric ensemble (NPT) in the next 50 ns. Finally, 1,000 ns production MD simulations were performed using the same conditions as the equilibration with a time step of 2 fs. In the restrained MD simulations, the distance between the radical carbon atom and the $C\alpha$ atom of quinonoid species was restrained in a range of 2.6–2.8 Å, based on the DFT-computed transition-state geometry, with a harmonic potential of 100 $kcal·mol^{-1}·Å^{-2}$. After the MD simulations, clustering analysis was carried out using the CPPTRAJ module[19] to identify the most populated structure from the classical MD simulations. The RMSD value was used as the distance metric in the clustering analysis.

Substrate entrance tunnels were analyzed using CAVER Analyst 2.0.[28] A total of 160 snapshots were extracted at 5 ns intervals from the final 800 ns of the classical MD trajectories for each enzyme variant. The radical was removed before tunnel analysis. The starting point was defined using Cα atom of the quinonoid intermediate. CAVER calculations were performed with a probe radius of 0.9 Å, shell radius of 3.0 Å, shell depth of 4.0 Å. A clustering threshold of 6.0 Å was used to group geometrically similar tunnels.

#### Density Functional Theory Calculations

Density functional theory (DFT) calculations were performed using the Gaussian 16 software.[20] Geometries of intermediates and transition states were optimized using the dispersion-corrected[21] B3LYP-D3 functional[22] with 6-31G(d) basis set. Vibrational frequency calculations were performed at the same level of theory as their respective geometry optimizations to confirm that the obtained transition states connect their respective minima. Quasi-harmonic approximation was performed with the Cramer-Truhlar approach[23] using the GoodVibes package,[24] in which all vibrational frequencies below 100 $cm^{-1}$ were shifted to 100 $cm^{-1}$ in entropy calculations. Single-point energy calculations were carried out using the ωB97X-D functional[25] with the 6-311+G(2d,2p) basis set. Solvation energy corrections were calculated in the single-point energy calculations using the SMD solvation model.[26] Chlorobenzene solvent ($\varepsilon = 5.697$) was used to mimic the actual dielectric constant within enzyme active site.[27]

#### Restrained classical MD simulations for the radical addition to enzyme-bound quinonoid intermediate

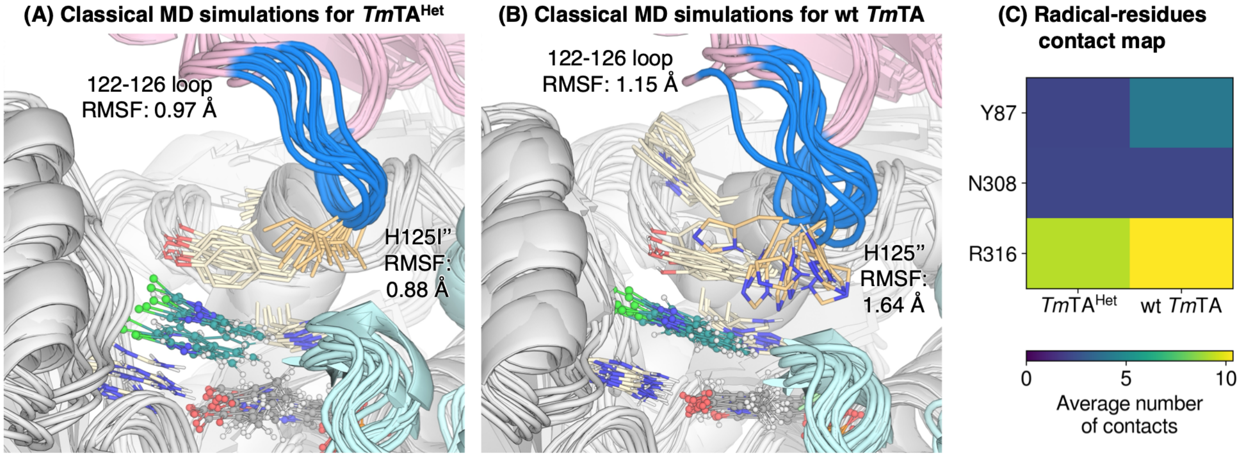


**Figure S16. Restrained MD simulation for the radical addition to quinonoid intermediate.** (A) Overlay of the 10 most populated clusters from restrained classical MD simulations of *Tm*TA$^{Het}$. (B) Overlay of the 10 most populated clusters from restrained classical MD simulations of wt *Tm*TA. The RMSF of the 122–126 loop in chain C, highlighted in blue, was calculated by averaging the Cα RMSF values of these residues, whereas the RMSF of residue 125 was calculated using all heavy atoms. (C) Average number of atom–atom contacts per frame between the radical and selected active site residues, calculated using a 4 Å distance cutoff. Only residues with an average contact count greater than 0.25 are shown.

#### Classical MD simulations of the enzymatic quinonoid intermediate

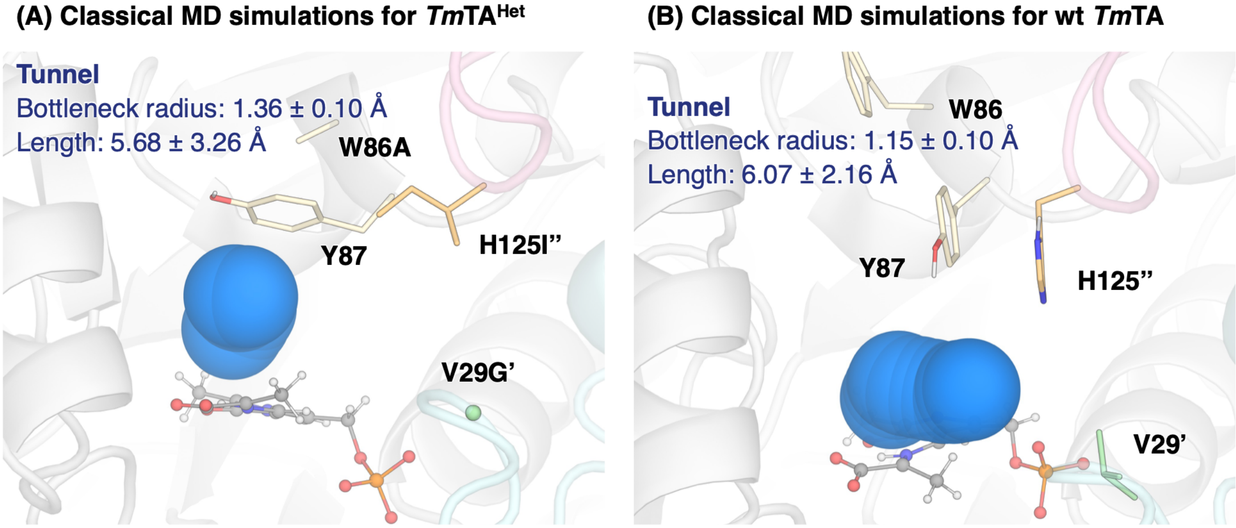


**Figure S17. Classical MD simulations for the enzymatic quinonoid intermediate.** (A) The most populated structure from clustering analysis of the classical MD trajectories of *Tm*$TA^{Het}$. (B) The most populated structure from clustering analysis of the classical MD trajectories of wt *Tm*TA. Substrate entrance tunnels were analyzed on 160 snapshots extracted every 5 ns from the final 800 ns of the MD trajectories using CAVER Analyst 2.0.[28] For clarity, only the substrate entrance tunnels identified in the most populated conformations are shown.

### Cartesian Coordinates and Energies of DFT-Computed Structures

#### PLP cofactor

| | |
|---|---|
| B3LYP-D3 SCF energy (au): | -1403.72997924 |
| B3LYP-D3 enthalpy (au): | -1403.47391824 |
| B3LYP-D3 free energy (au): | -1403.54552224 |
| wB97X-D SCF energy (au): | -1404.22975281 |
| wB97X-D enthalpy (au): | -1403.97369181 |
| wB97X-D free energy (au): | -1404.04529581 |
| wB97X-D free energy (quasi-harmonic) (au): | -1404.04180157 |

Cartesian coordinates

| ATOM | X | Y | Z |
|---|---|---|---|
| N | -9.7040370000 | -1.4977790000 | 17.1842070000 |
| C | -10.3726350000 | -2.5621890000 | 16.7885080000 |
| C | -11.3524810000 | -3.1996620000 | 17.8011200000 |
| O | -11.9851980000 | -4.2073860000 | 17.3808880000 |
| P | -7.1830670000 | -1.2086940000 | 12.8816160000 |
| O | -11.4085240000 | -2.6441360000 | 18.9305560000 |
| N | -6.9258320000 | 2.7670720000 | 17.8016140000 |
| C | -7.9532700000 | 2.2108190000 | 18.5825330000 |
| C | -8.3008960000 | 2.9342320000 | 19.8419330000 |
| C | -8.5531870000 | 0.9816290000 | 18.2564200000 |
| O | -9.4128150000 | 0.4186100000 | 19.0285210000 |
| C | -8.1537980000 | 0.3589610000 | 16.9592120000 |
| C | -8.7461270000 | -0.7919840000 | 16.4693140000 |
| C | -7.0838590000 | 0.9810770000 | 16.1904170000 |
| C | -6.4920930000 | 0.3102420000 | 14.9553520000 |
| C | -6.5622690000 | 2.1678820000 | 16.6110460000 |
| O | -5.6949110000 | -1.1473650000 | 12.5048230000 |
| O | -8.1997600000 | -0.9473910000 | 11.7707000000 |
| O | -7.5362880000 | -2.3318480000 | 13.8928580000 |
| O | -7.3985760000 | 0.2519320000 | 13.9011240000 |
| H | -5.7795620000 | 2.6750280000 | 16.0502810000 |
| H | -6.8484580000 | 3.7798540000 | 17.8325380000 |

| | | | |
|---|---|---|---|
| H | -8.4587340000 | -1.1999710000 | 15.4991760000 |
| H | -9.9108730000 | -1.1209700000 | 18.1315620000 |
| H | -9.1370380000 | 2.3953850000 | 20.2983300000 |
| H | -7.4721690000 | 2.9753500000 | 20.5777580000 |
| H | -8.6053420000 | 3.9886690000 | 19.6696930000 |
| H | -6.1664610000 | -0.7032620000 | 15.2470440000 |
| H | -5.5654960000 | 0.8620750000 | 14.6773390000 |
| C | -10.2243090000 | -3.0810840000 | 15.3971720000 |
| H | -10.7679160000 | -2.4196170000 | 14.7021320000 |
| H | -9.1923460000 | -3.0687120000 | 15.0013870000 |
| H | -10.6817430000 | -4.0718710000 | 15.3537630000 |

**Pyridinylmethyl radical**

| | |
|---|---|
| B3LYP-D3 SCF energy (au): | -746.548618804 |
| B3LYP-D3 enthalpy (au): | -746.447393804 |
| B3LYP-D3 free energy (au): | -746.486924804 |
| wB97X-D SCF energy (au): | -746.550095296 |
| wB97X-D enthalpy (au): | -746.448870296 |
| wB97X-D free energy (au): | -746.488401296 |
| wB97X-D free energy (quasi-harmonic) (au): | -746.488401492 |

Cartesian coordinates

| ATOM | X | Y | Z |
|---|---|---|---|
| C | -9.0587310000 | -3.6416650000 | 18.4755250000 |
| H | -8.2615820000 | -3.3740130000 | 17.7898820000 |
| C | -9.7471630000 | -4.8580530000 | 18.3450800000 |
| C | -10.8003330000 | -5.2508410000 | 19.2231070000 |
| C | -9.4289910000 | -5.7882960000 | 17.3098730000 |
| C | -11.4390380000 | -6.4620590000 | 19.0413990000 |
| H | -11.0961040000 | -4.5913890000 | 20.0347980000 |
| H | -8.6347760000 | -5.5508690000 | 16.6034750000 |
| C | -11.0140260000 | -7.2730260000 | 17.9750520000 |
| H | -12.2424470000 | -6.7883140000 | 19.6919670000 |
| H | -9.3047150000 | -2.9380910000 | 19.2638800000 |
| N | -10.0409750000 | -6.9540470000 | 17.1312370000 |

| | | | |
|---|---|---|---|
| Cl | -11.8106300000 | -8.8198870000 | 17.7221580000 |

**TS1**

| | |
|---|---|
| B3LYP-D3 SCF energy (au): | -2150.34215107 |
| B3LYP-D3 enthalpy (au): | -2149.98373207 |
| B3LYP-D3 free energy (au): | -2150.07707807 |
| wB97X-D SCF energy (au): | -2150.79153131 |
| wB97X-D enthalpy (au): | -2150.43311231 |
| wB97X-D free energy (au): | -2150.52645831 |
| wB97X-D free energy (quasi-harmonic) (au): | -2150.51838724 |

Cartesian coordinates

| ATOM | X | Y | Z |
|---|---|---|---|
| N | -9.6862780000 | -1.3934590000 | 17.2571740000 |
| C | -10.2710910000 | -2.5561390000 | 16.9623380000 |
| C | -11.4821040000 | -2.9408530000 | 17.8417420000 |
| O | -12.2761130000 | -3.7603480000 | 17.3213260000 |
| P | -7.2601660000 | -0.7611550000 | 12.7320720000 |
| O | -11.5211290000 | -2.3997040000 | 18.9819210000 |
| N | -6.8379200000 | 2.8229300000 | 17.8148740000 |
| C | -7.8681870000 | 2.3142840000 | 18.6033660000 |
| C | -8.2086230000 | 3.0649090000 | 19.8483170000 |
| C | -8.5216860000 | 1.1047550000 | 18.2675410000 |
| O | -9.4247660000 | 0.6105680000 | 19.0225360000 |
| C | -8.1157940000 | 0.4469400000 | 16.9916550000 |
| C | -8.7136460000 | -0.7227540000 | 16.5414640000 |
| C | -7.0429520000 | 1.0502880000 | 16.2176290000 |
| C | -6.4993520000 | 0.4010120000 | 14.9618380000 |
| C | -6.4722550000 | 2.2171610000 | 16.6375190000 |
| O | -5.7780590000 | -0.7350340000 | 12.3257950000 |
| O | -8.2521540000 | -0.3384550000 | 11.6503170000 |
| O | -7.6483520000 | -2.0280070000 | 13.5265940000 |
| O | -7.4164150000 | 0.5006340000 | 13.9004140000 |
| H | -5.6768310000 | 2.7021710000 | 16.0788480000 |
| H | -6.5806880000 | 3.7913780000 | 17.9526590000 |

| | | | |
|---|---|---|---|
| H | -8.4466920000 | -1.1414870000 | 15.5743930000 |
| H | -9.9552460000 | -0.9549610000 | 18.1559430000 |
| H | -9.0545740000 | 2.5488830000 | 20.3111580000 |
| H | -7.3797780000 | 3.0999910000 | 20.5814140000 |
| H | -8.4964190000 | 4.1175710000 | 19.6546800000 |
| H | -6.2731300000 | -0.6551880000 | 15.1796890000 |
| H | -5.5370120000 | 0.8784670000 | 14.6955260000 |
| C | -10.0437080000 | -3.2047110000 | 15.6356000000 |
| H | -10.5728070000 | -2.6416900000 | 14.8514110000 |
| H | -8.9946910000 | -3.2156870000 | 15.3255810000 |
| H | -10.4597510000 | -4.2119020000 | 15.6762240000 |
| C | -8.8780290000 | -4.1318810000 | 18.4385900000 |
| H | -7.9633420000 | -3.9979320000 | 17.8677690000 |
| C | -9.4481620000 | -5.4006910000 | 18.5767160000 |
| C | -10.6472640000 | -5.6302120000 | 19.3433120000 |
| C | -8.9048430000 | -6.5858270000 | 17.9693120000 |
| C | -11.1377210000 | -6.9099140000 | 19.5139410000 |
| H | -11.1706370000 | -4.7683310000 | 19.7493660000 |
| H | -8.0294650000 | -6.4952790000 | 17.3250630000 |
| C | -10.4435720000 | -7.9647480000 | 18.9011690000 |
| H | -12.0447410000 | -7.0991920000 | 20.0815180000 |
| H | -9.1904800000 | -3.3283610000 | 19.0900810000 |
| N | -9.3761410000 | -7.8236630000 | 18.1420150000 |
| Cl | -11.0375910000 | -9.6693040000 | 19.1775480000 |

(28) Jurcik, A.; Bednar, D.; Byska, J.; Marques, S. M.; Furmanova, K.; Daniel, L.; Kokkonen, P.; Brezovsky, J.; Strnad, O.; Stourac, J.; et al. CAVER Analyst 2.0: analysis and visualization of

channels and tunnels in protein structures and molecular dynamics trajectories. *Bioinformatics* **2018**, *34* (20), 3586–3588.

### XIV. $^{1}H$, $^{13}C$, $^{11}B$, $^{19}F$ NMR spectra of compounds

$^{1}H$ NMR (500 MHz, DMSO-$d_6$) spectrum of 1-((6-chloropyridin-3-yl)methyl)-2,4,6-triphenylpyridin-1-ium tetrafluoroborate (**1a**)

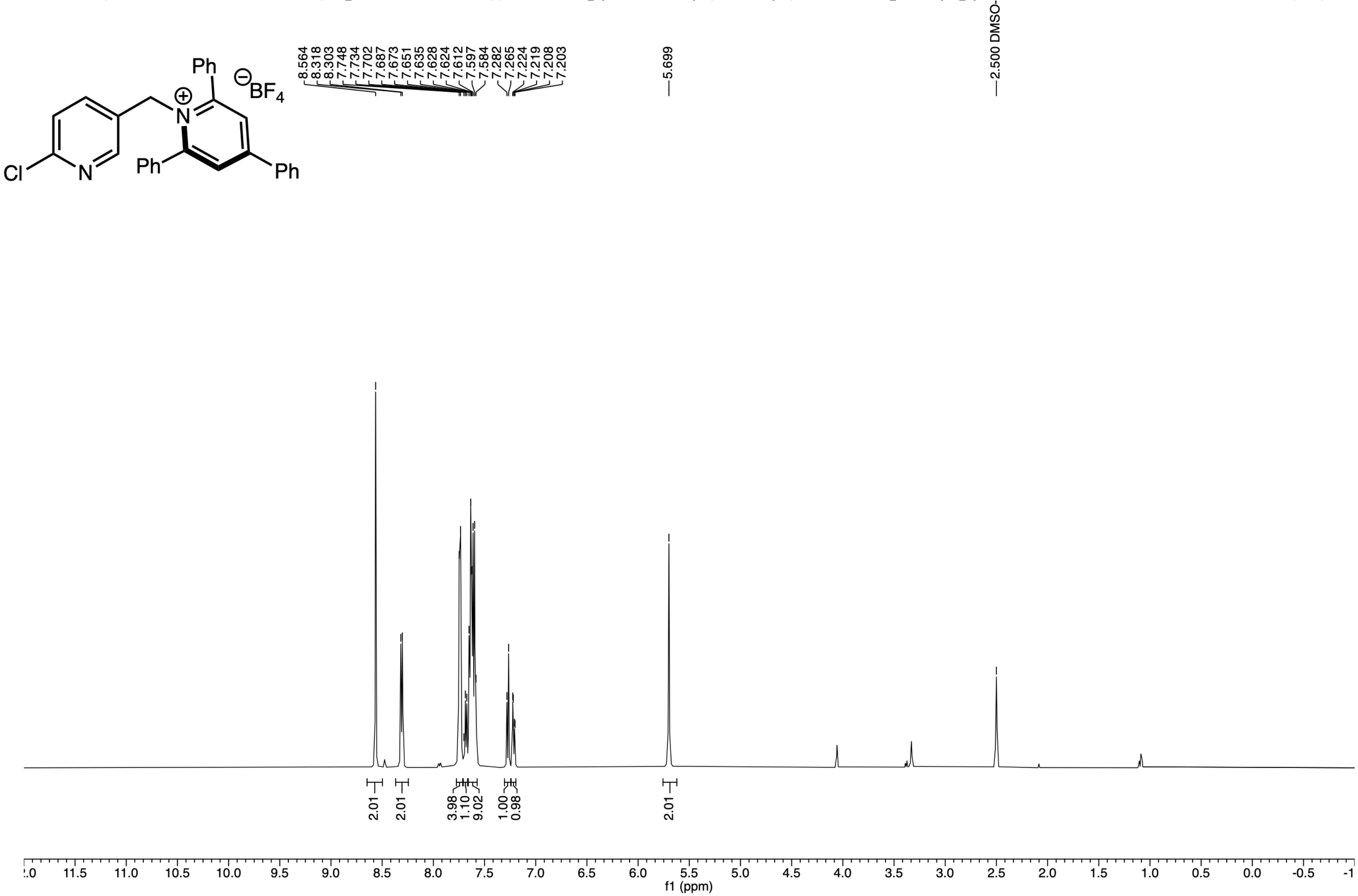

$^{13}C$ NMR (126 MHz, DMSO-$d_6$) spectrum of 1-((6-chloropyridin-3-yl)methyl)-2,4,6-triphenylpyridin-1-ium tetrafluoroborate (**1a**)

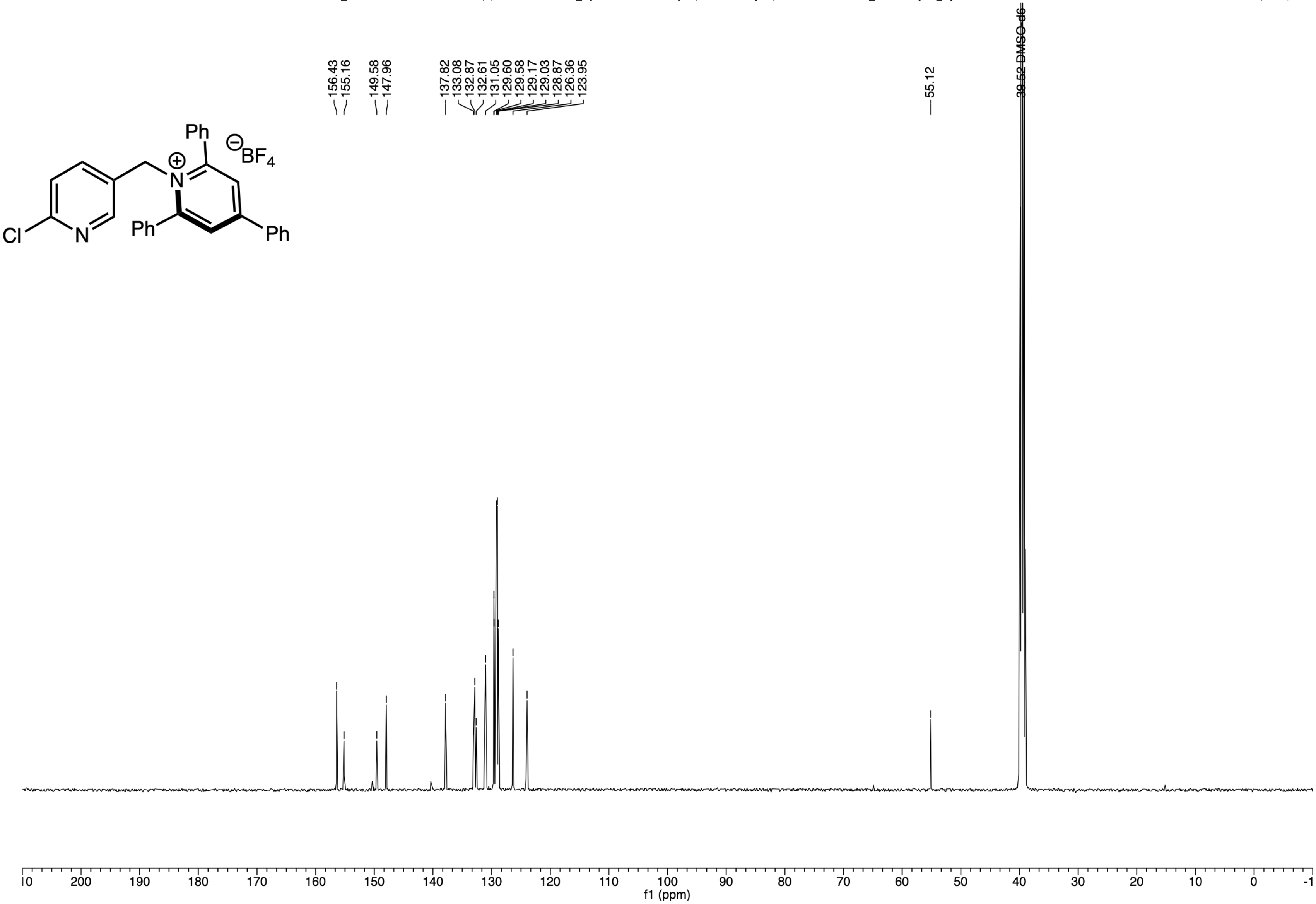

$^{19}F$ NMR (376 MHz, DMSO-$d_6$) spectrum of 1-((6-chloropyridin-3-yl)methyl)-2,4,6-triphenylpyridin-1-ium tetrafluoroborate (**1a**)

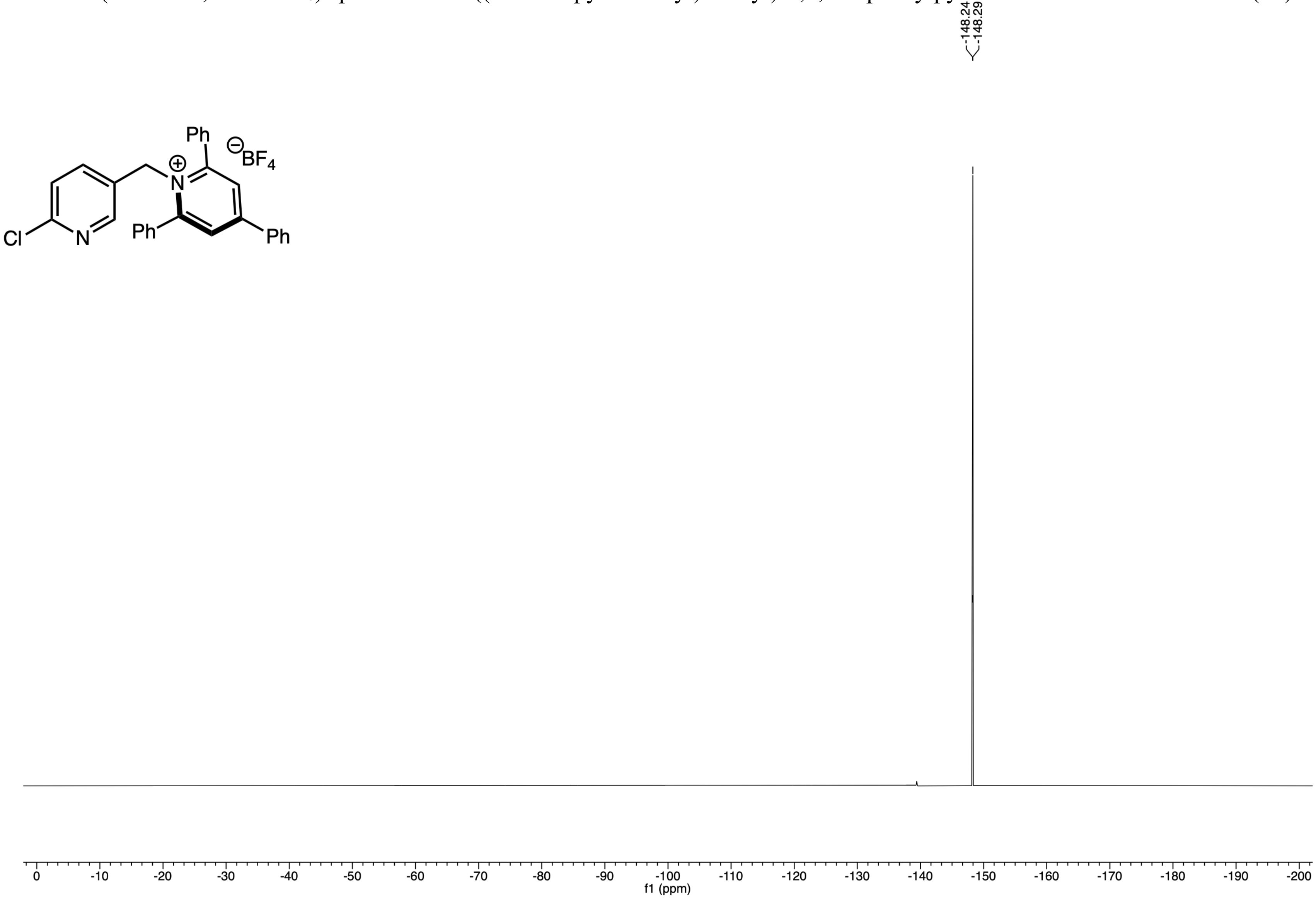

$^{11}B$ NMR (160 MHz, DMSO-$d_6$) spectrum of 1-((6-chloropyridin-3-yl)methyl)-2,4,6-triphenylpyridin-1-ium tetrafluoroborate (**1a**)

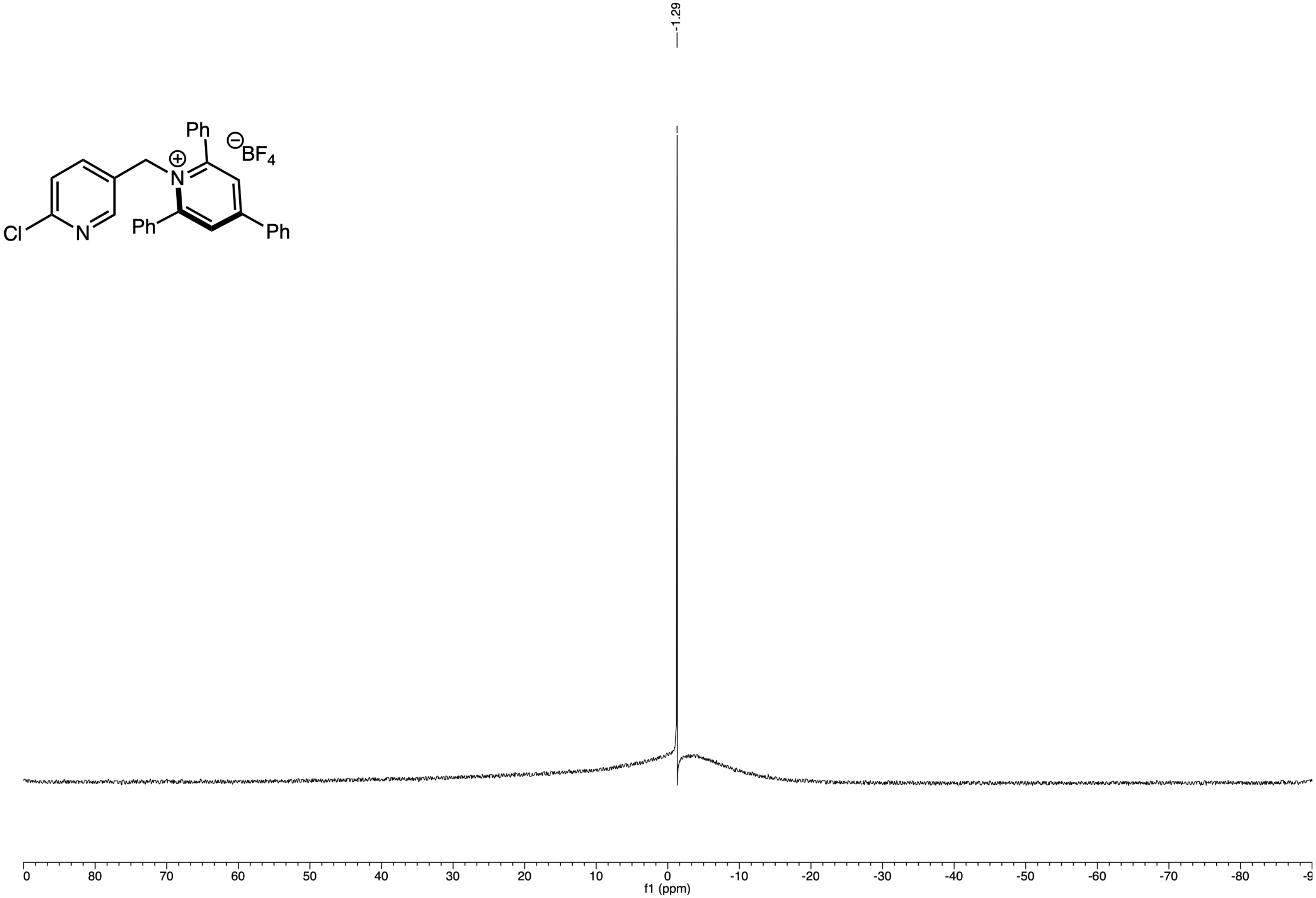

$^{1}H$ NMR (500 MHz, DMSO-$d_6$) spectrum of 2,4,6-triphenyl-1-(pyridin-3-ylmethyl)pyridin-1-ium tetrafluoroborate (**1b**)

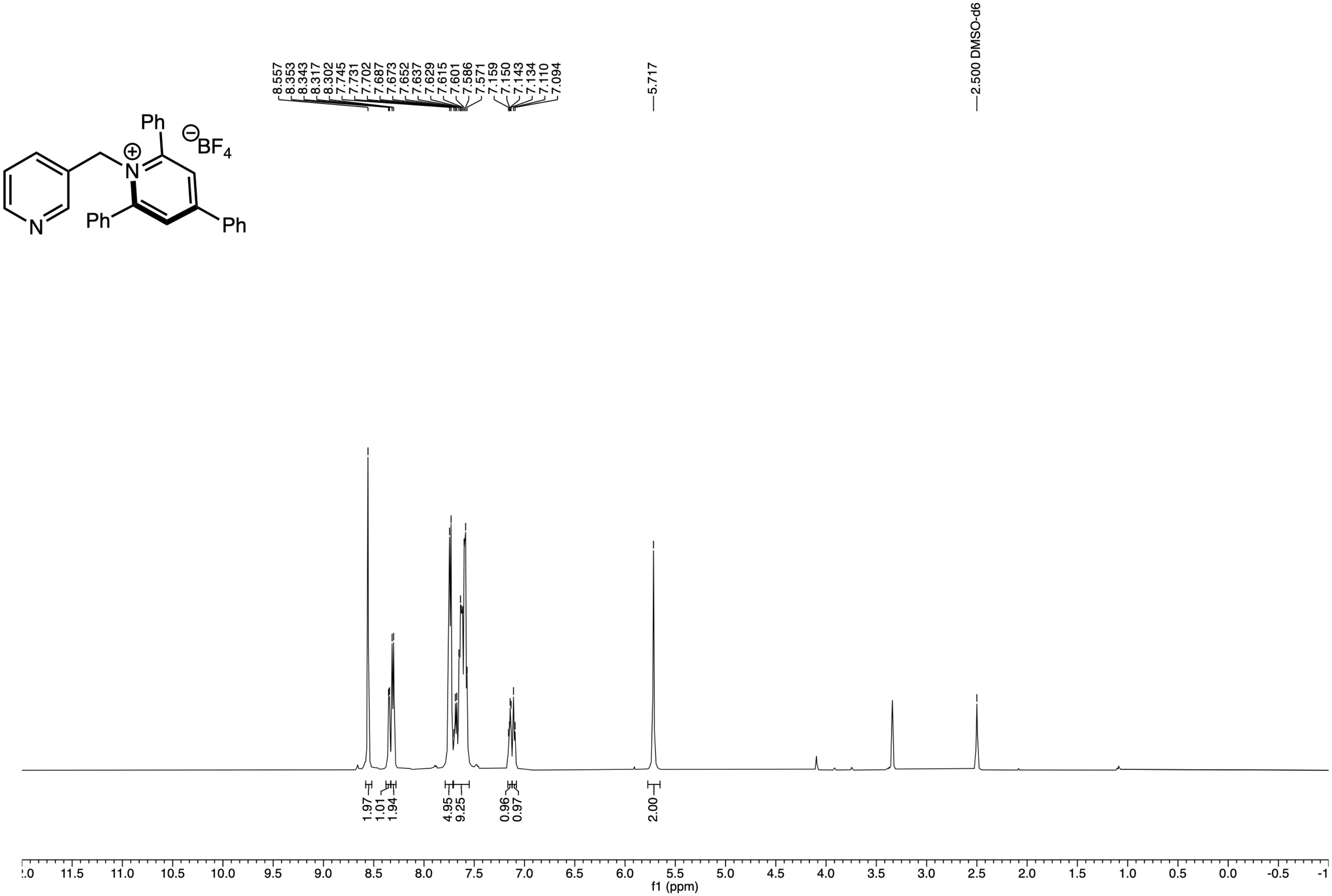

$^{13}C$ NMR (126 MHz, DMSO-$d_6$) spectrum of 2,4,6-triphenyl-1-(pyridin-3-ylmethyl)pyridin-1-ium tetrafluoroborate (**1b**)

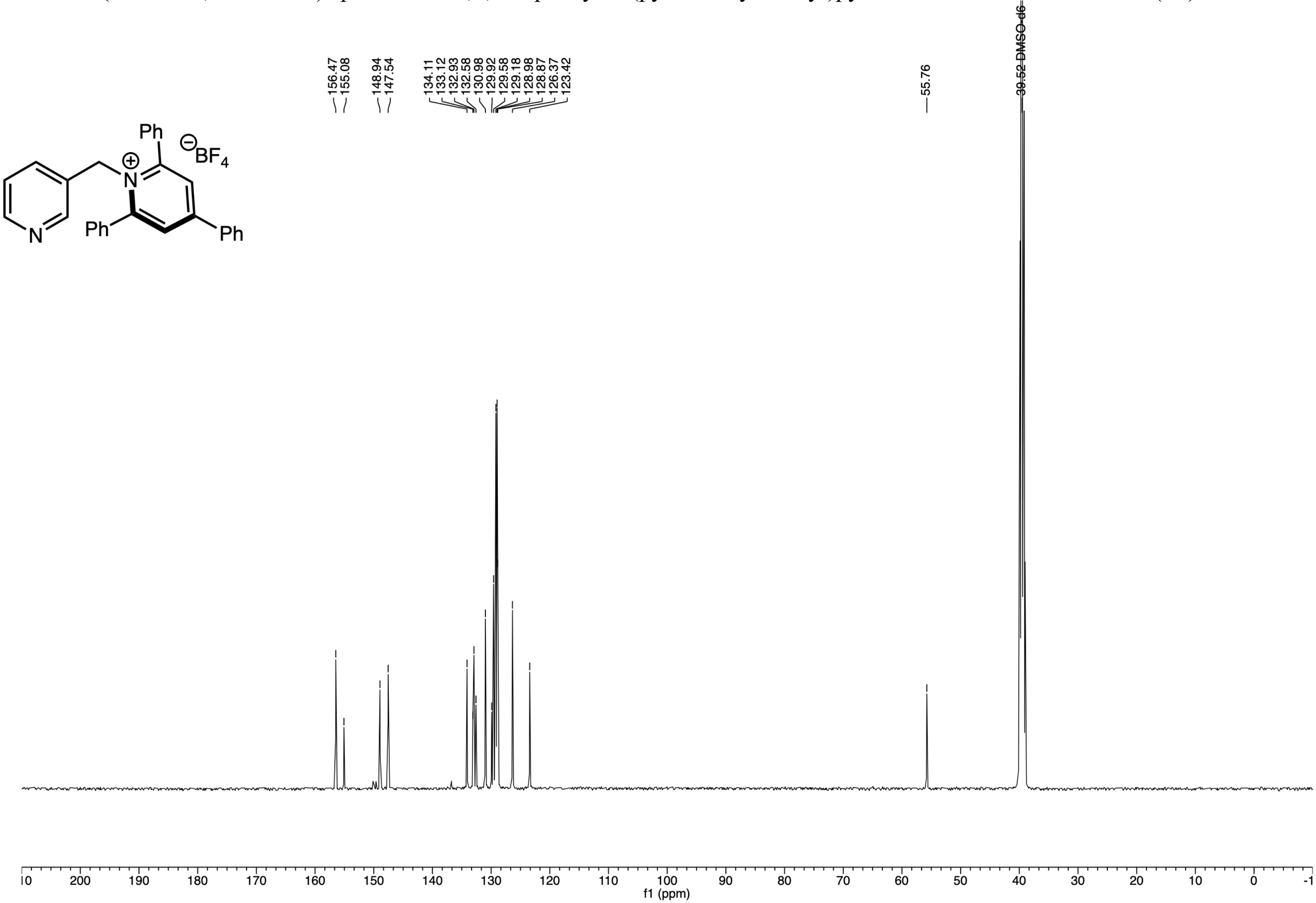

$^{19}F$ NMR (376 MHz, DMSO-$d_6$) spectrum of 2,4,6-triphenyl-1-(pyridin-3-ylmethyl)pyridin-1-ium tetrafluoroborate (**1b**)

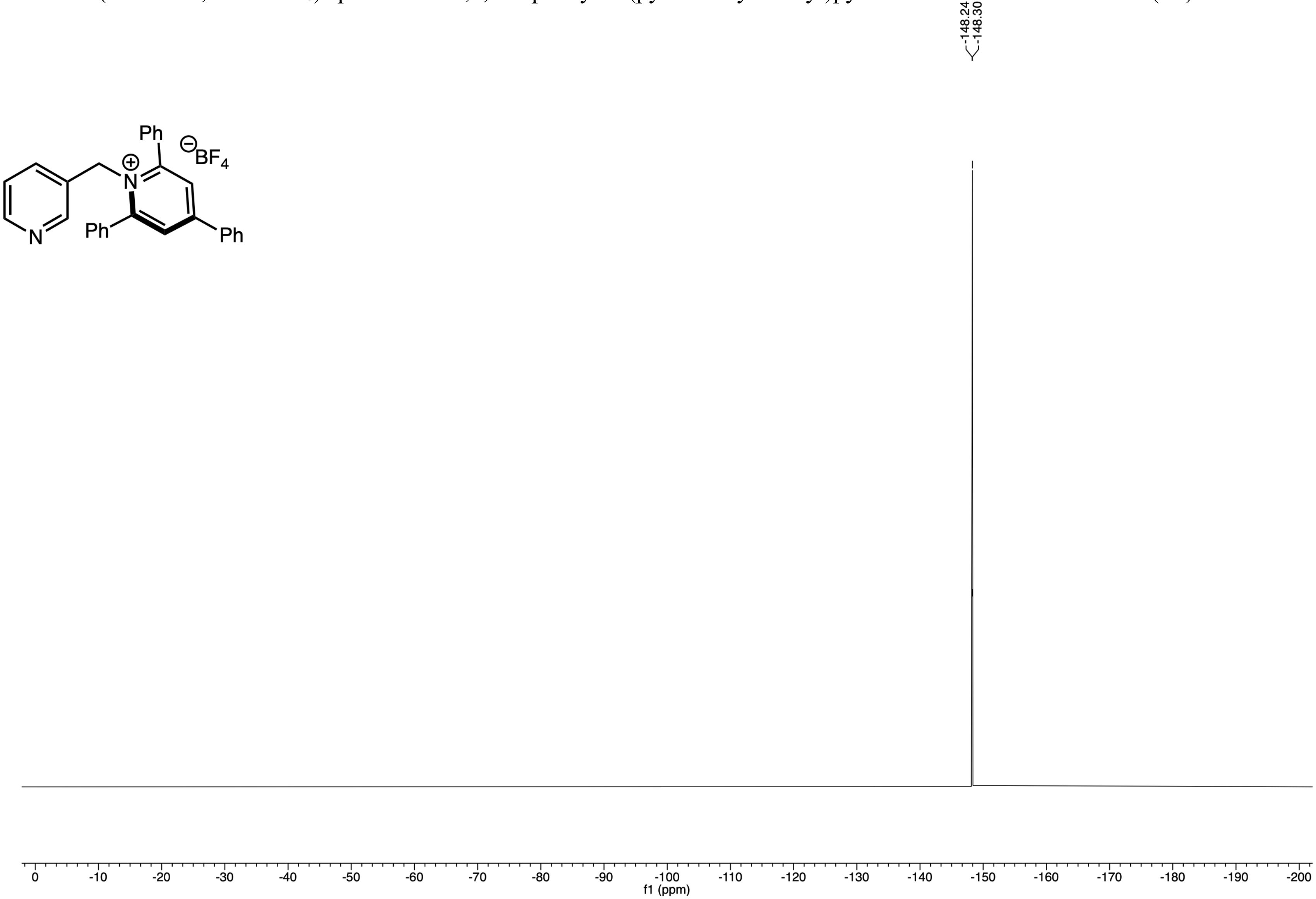

$^{11}B$ NMR (160 MHz, DMSO-$d_6$) spectrum of 2,4,6-triphenyl-1-(pyridin-3-ylmethyl)pyridin-1-ium tetrafluoroborate (**1b**)

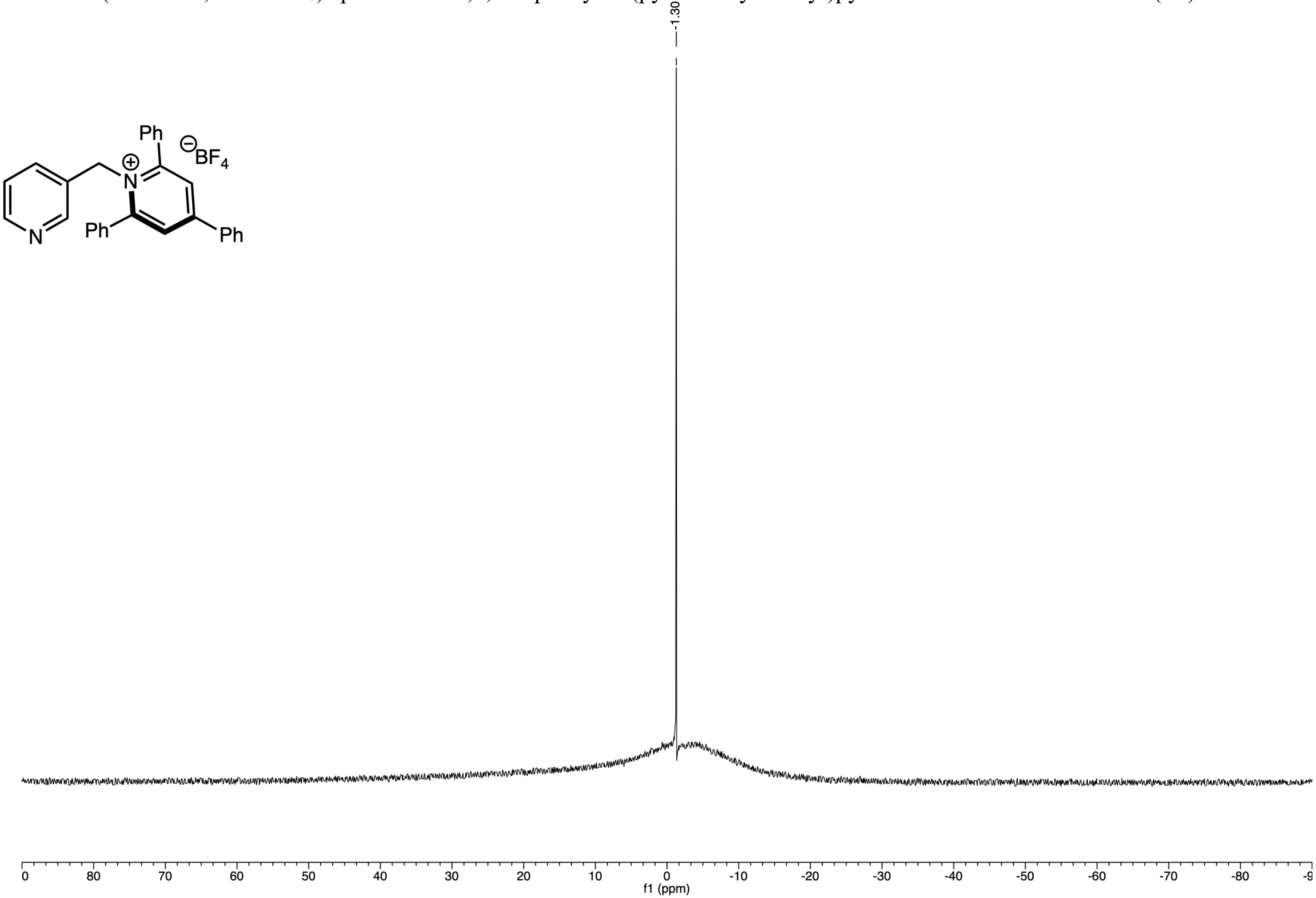

$^1H$ NMR (500 MHz, DMSO-$d_6$) spectrum of 1-((6-methoxypyridin-3-yl)methyl)-2,4,6-triphenylpyridin-1-ium tetrafluoroborate (**1c**)

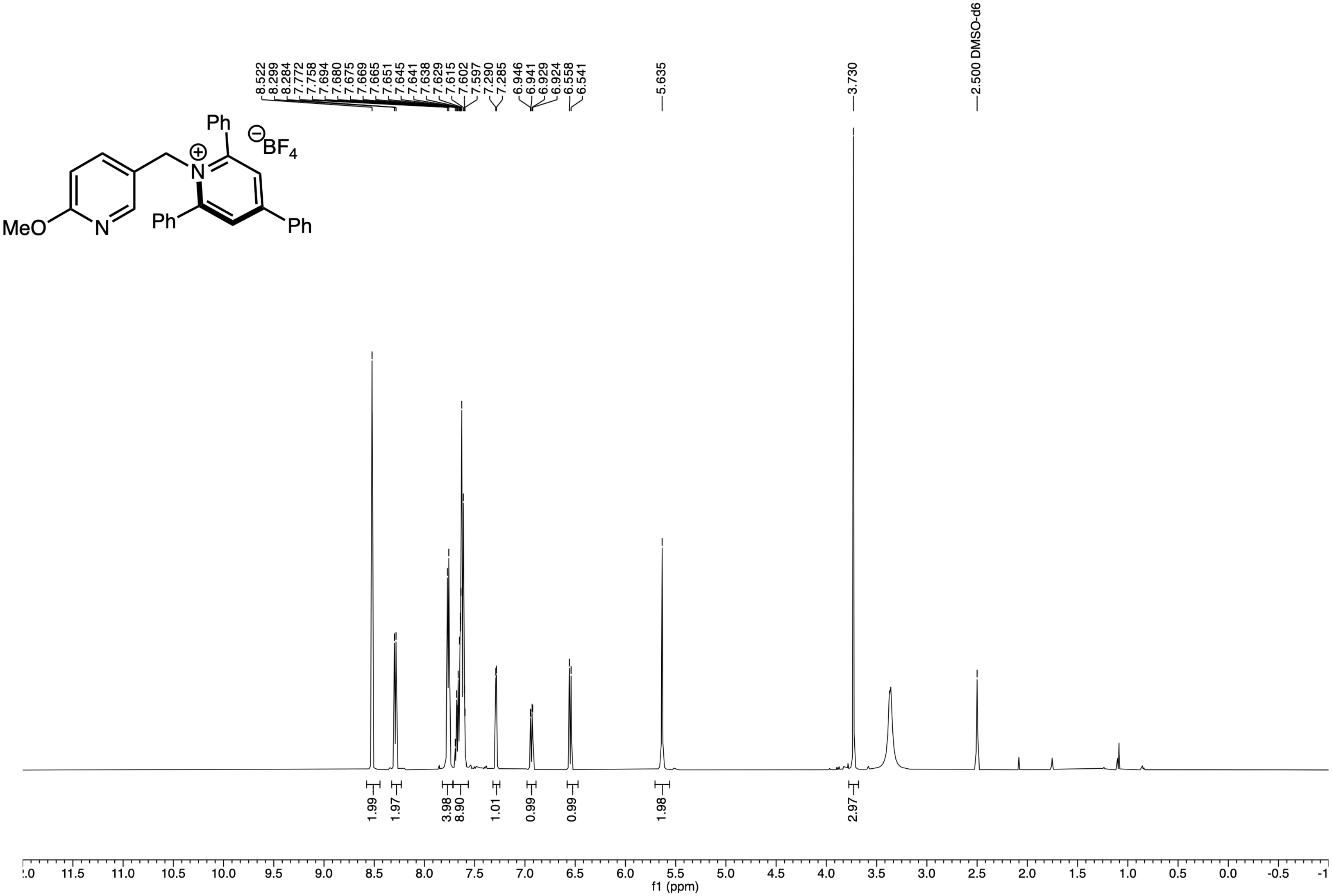

$^{13}C$ NMR (126 MHz, DMSO-$d_6$) spectrum of 1-((6-methoxypyridin-3-yl)methyl)-2,4,6-triphenylpyridin-1-ium tetrafluoroborate (**1c**)

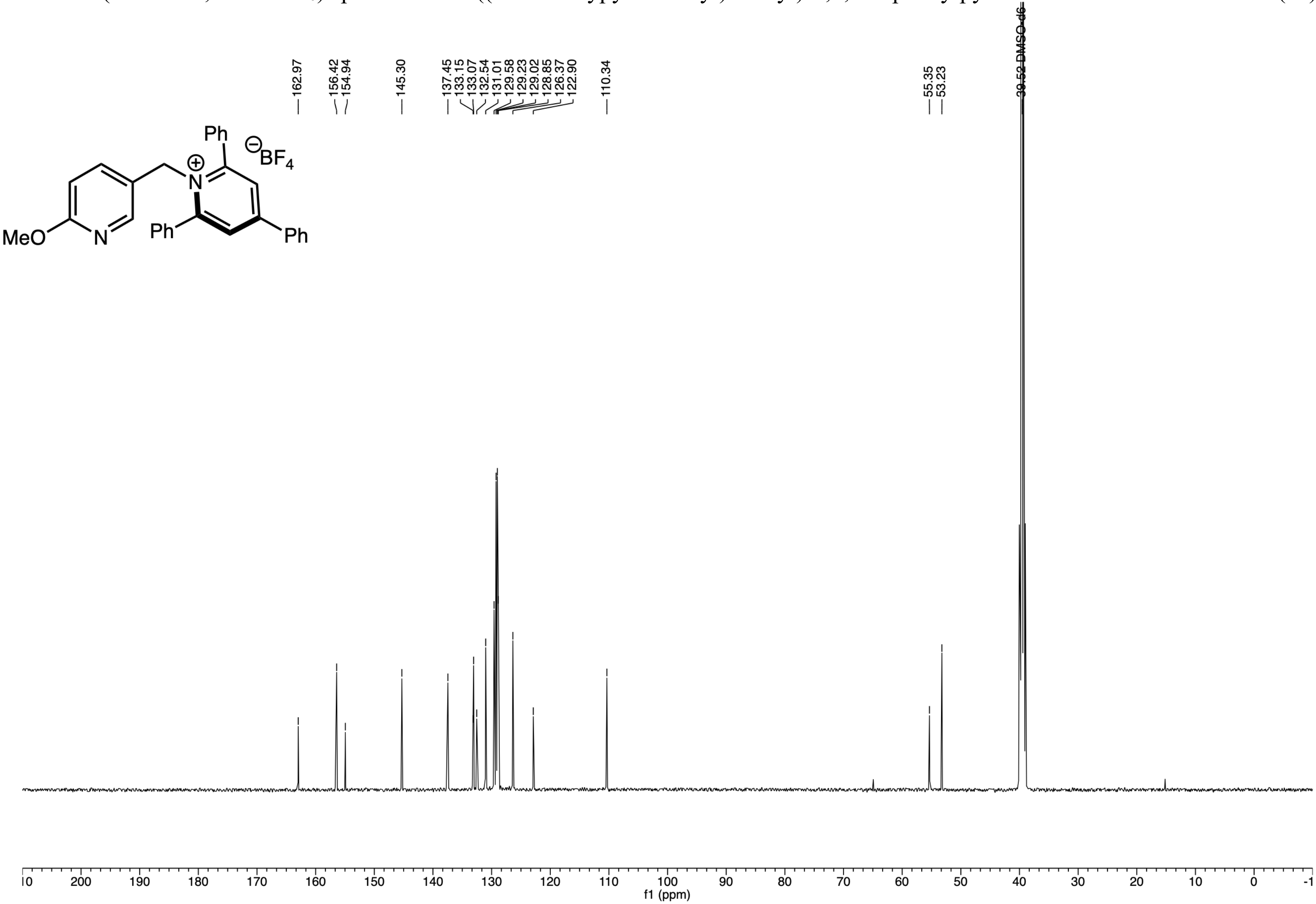

$^{19}F$ NMR (376 MHz, DMSO-$d_6$) spectrum of 1-((6-methoxypyridin-3-yl)methyl)-2,4,6-triphenylpyridin-1-ium tetrafluoroborate (**1c**)

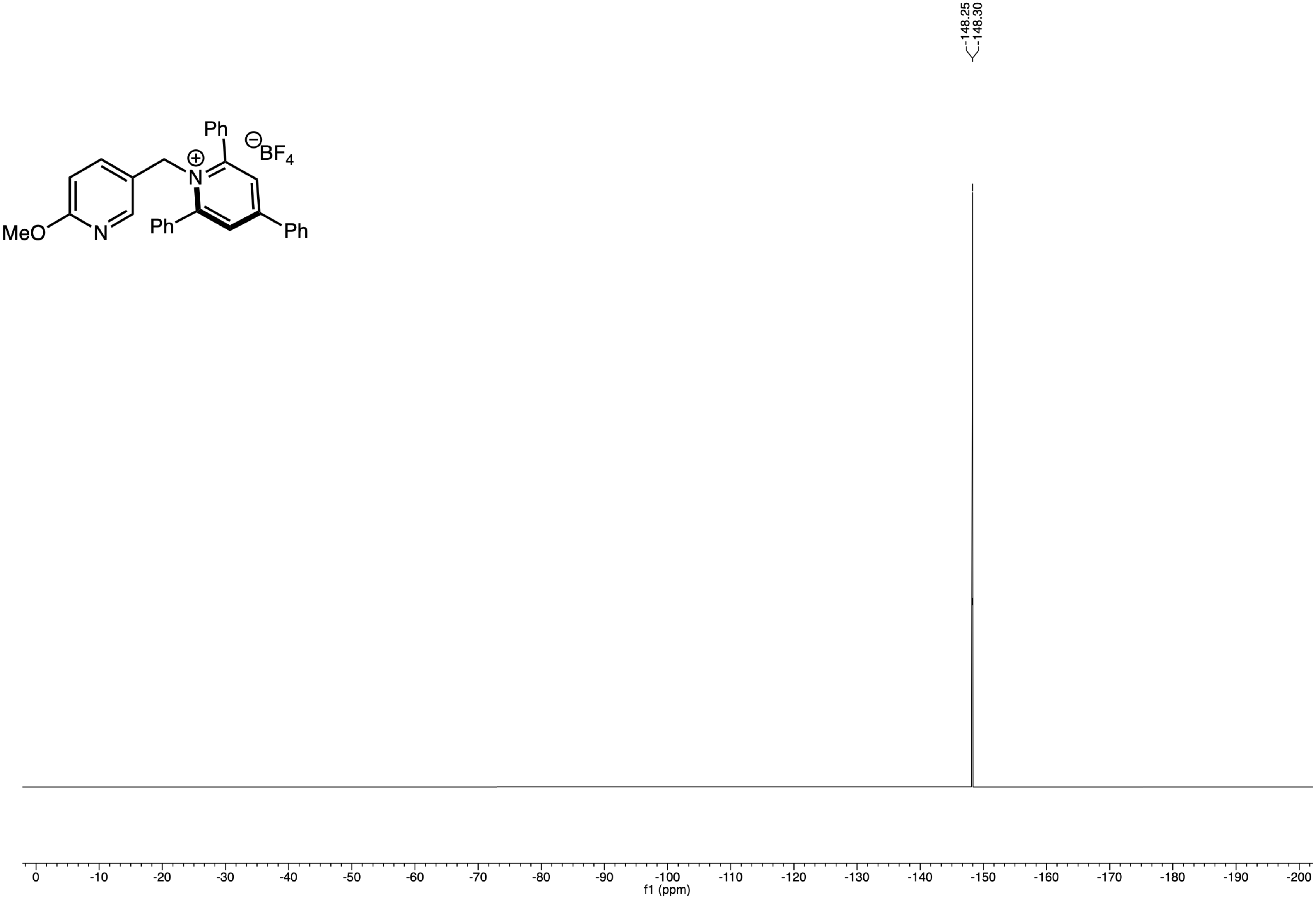

### $^{11}B$ NMR (160 MHz, DMSO-$d_6$) spectrum of 1-((6-methoxypyridin-3-yl)methyl)-2,4,6-triphenylpyridin-1-ium tetrafluoroborate (**1c**)

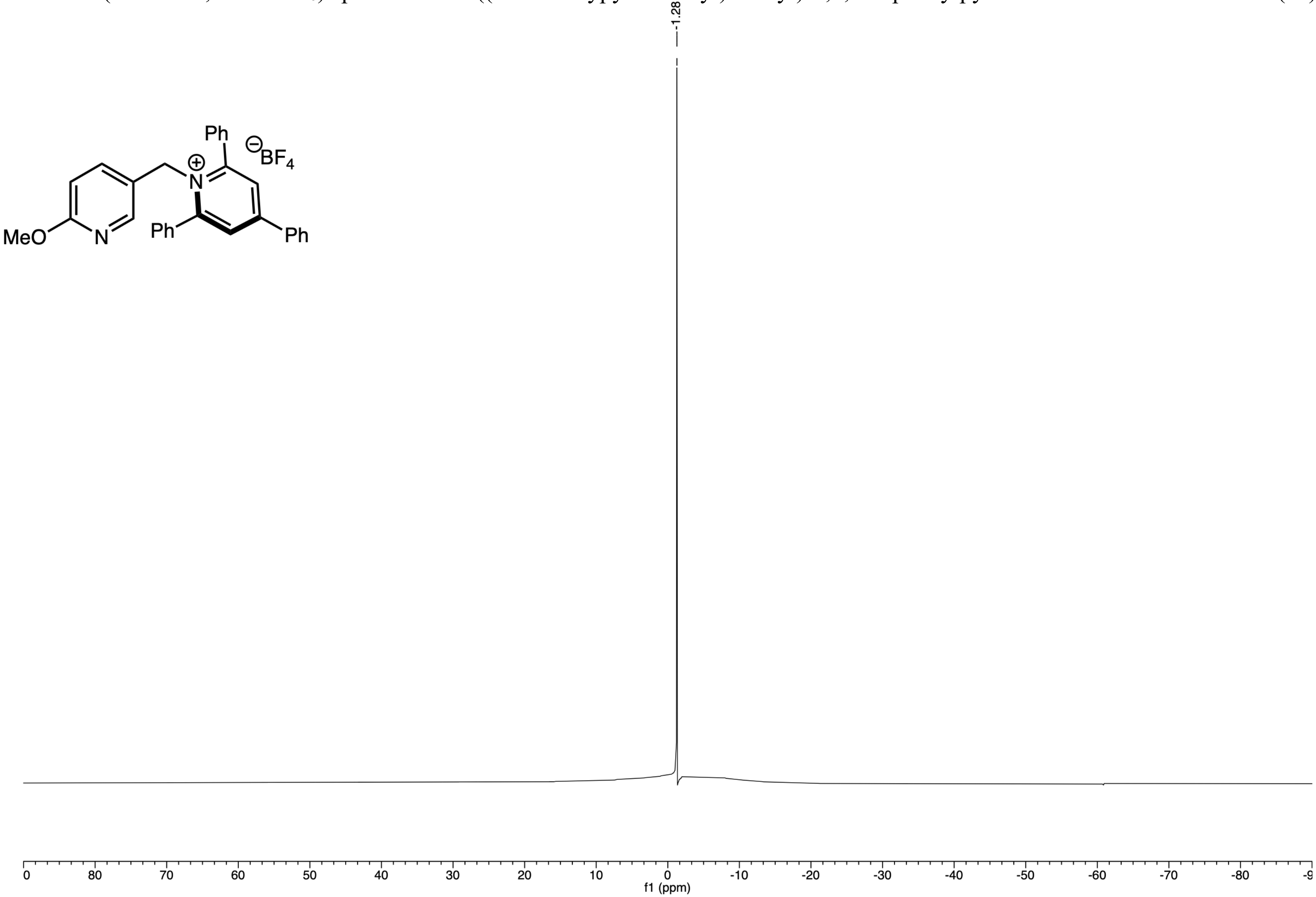

$^1H$ NMR (500 MHz, DMSO-$d_6$) spectrum of 1-((2-methylpyridin-3-yl)methyl)-2,4,6-triphenylpyridin-1-ium tetrafluoroborate (**1d**)

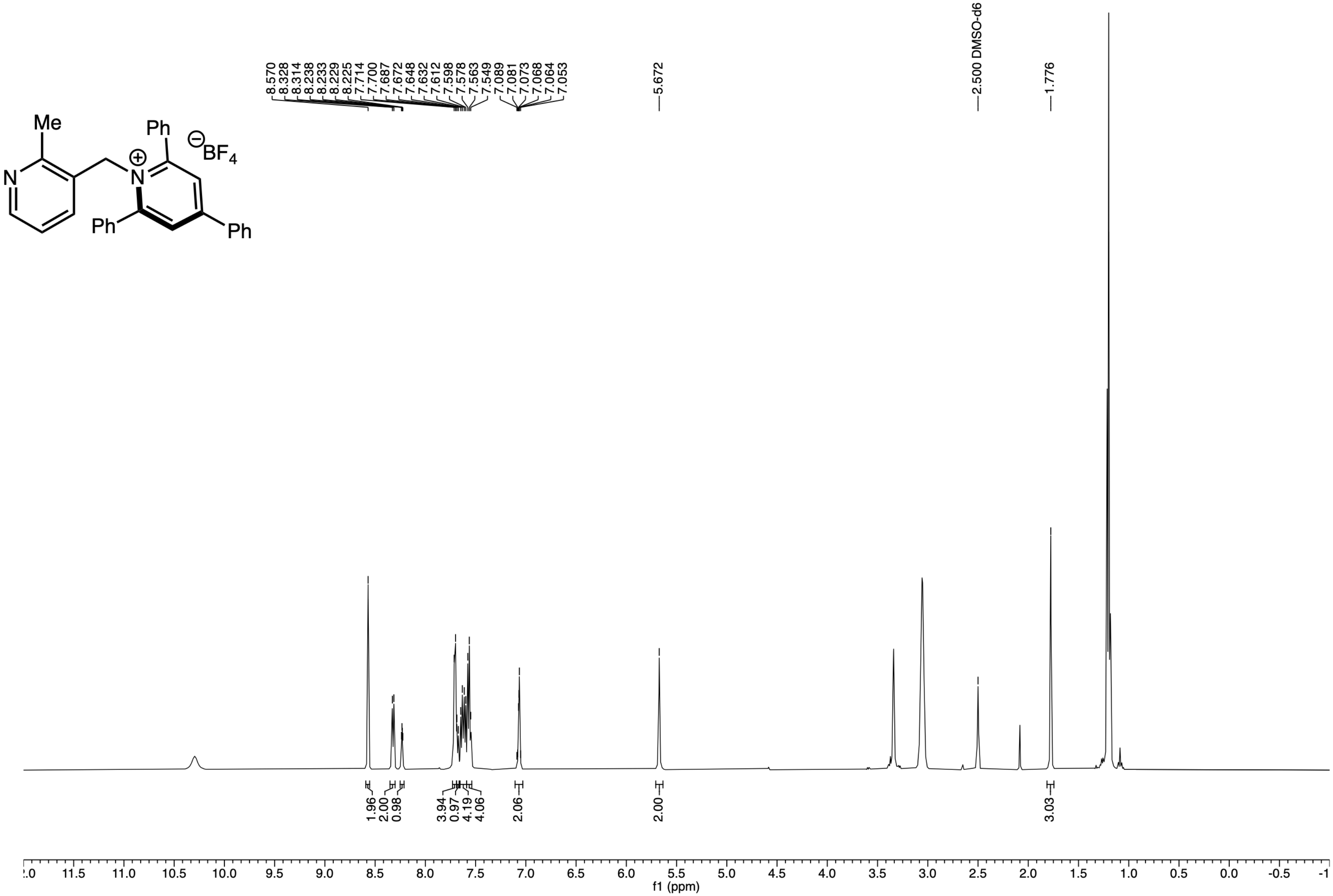

### $^{13}C$ NMR (126 MHz, DMSO-$d_6$) spectrum of 1-((2-methylpyridin-3-yl)methyl)-2,4,6-triphenylpyridin-1-ium tetrafluoroborate (**1d**)

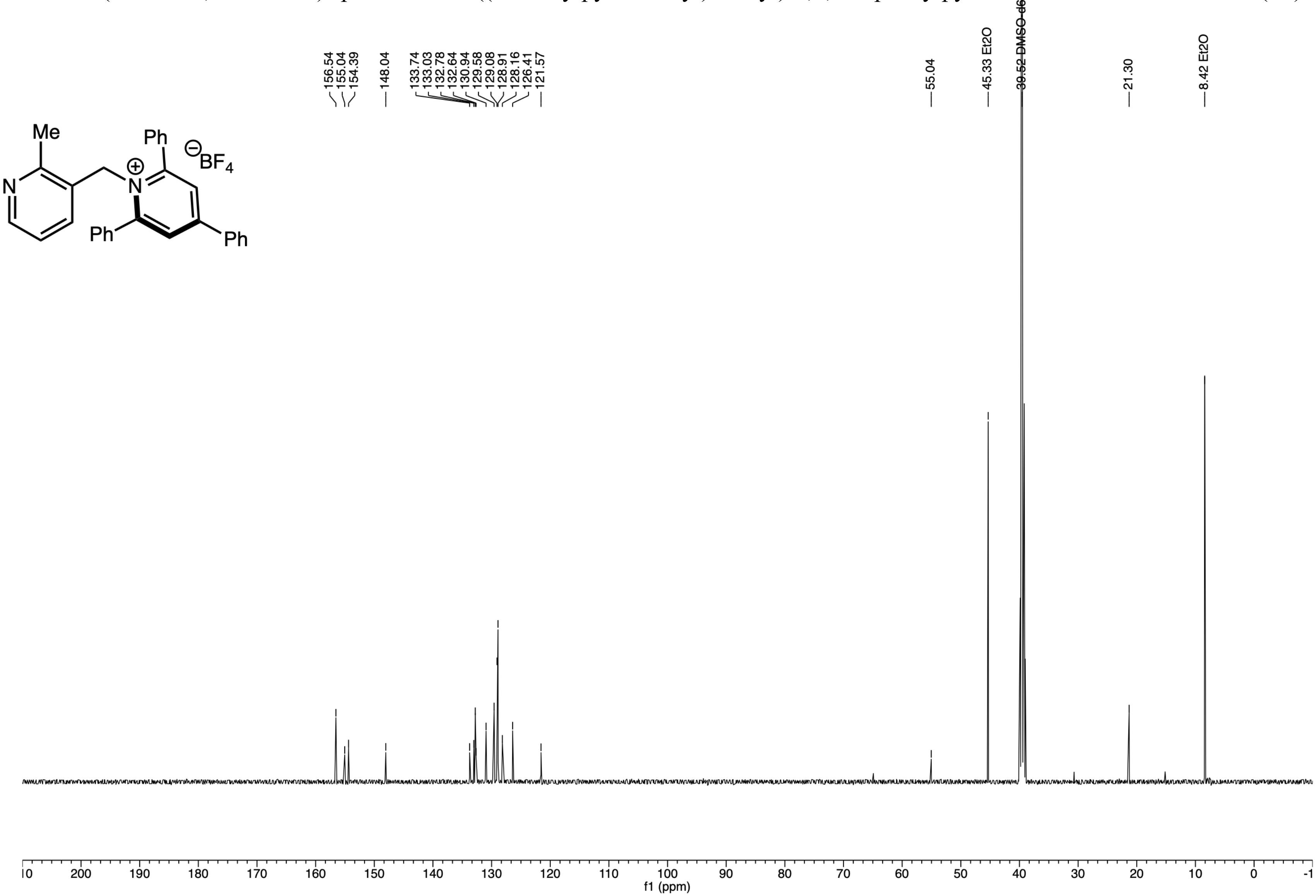

### $^{19}F$ NMR (376 MHz, DMSO-$d_6$) spectrum of 1-((2-methylpyridin-3-yl)methyl)-2,4,6-triphenylpyridin-1-ium tetrafluoroborate (**1d**)

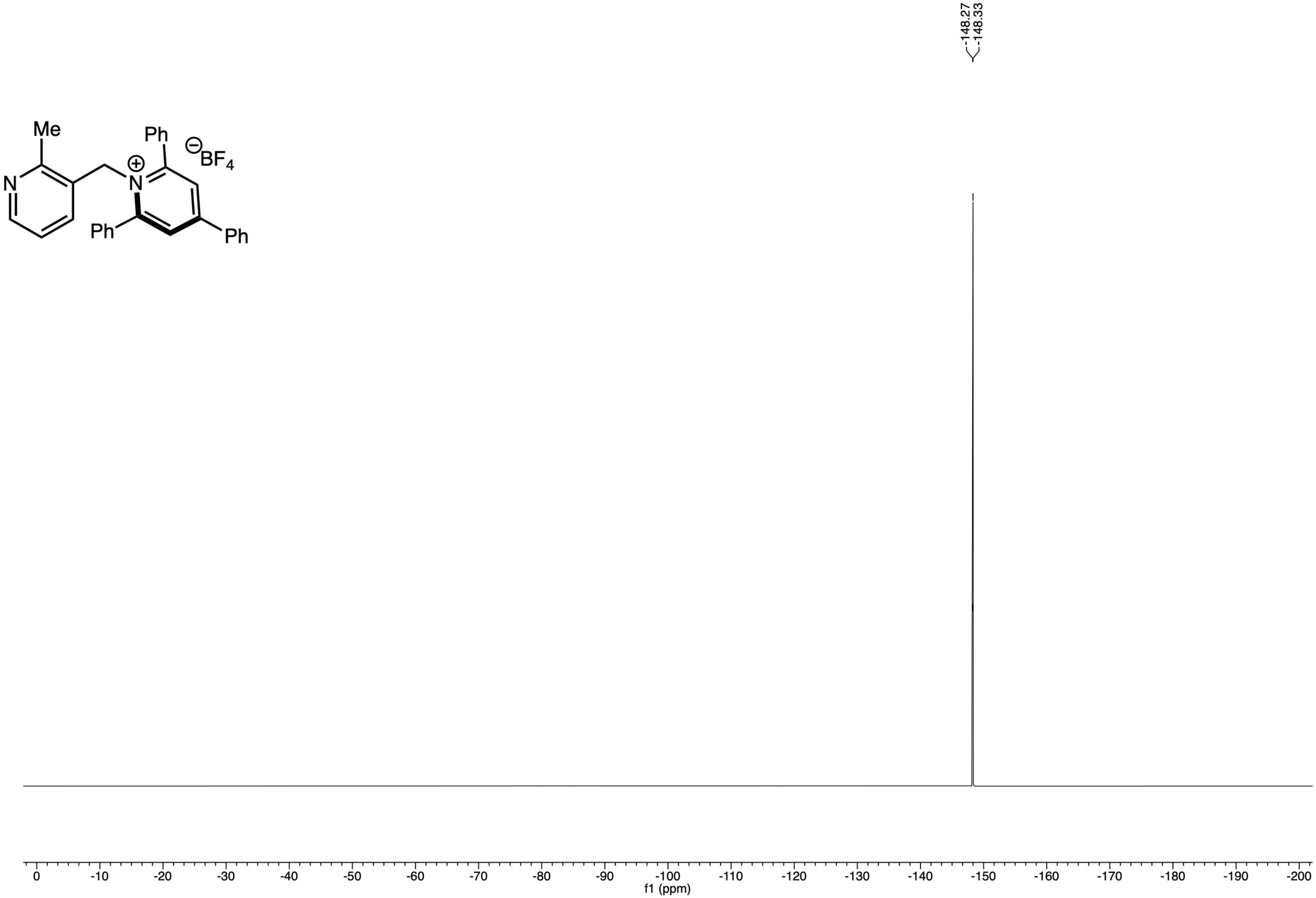

$^{11}B$ NMR (160 MHz, DMSO-$d_6$) spectrum of 1-((2-methylpyridin-3-yl)methyl)-2,4,6-triphenylpyridin-1-ium tetrafluoroborate (**1d**)

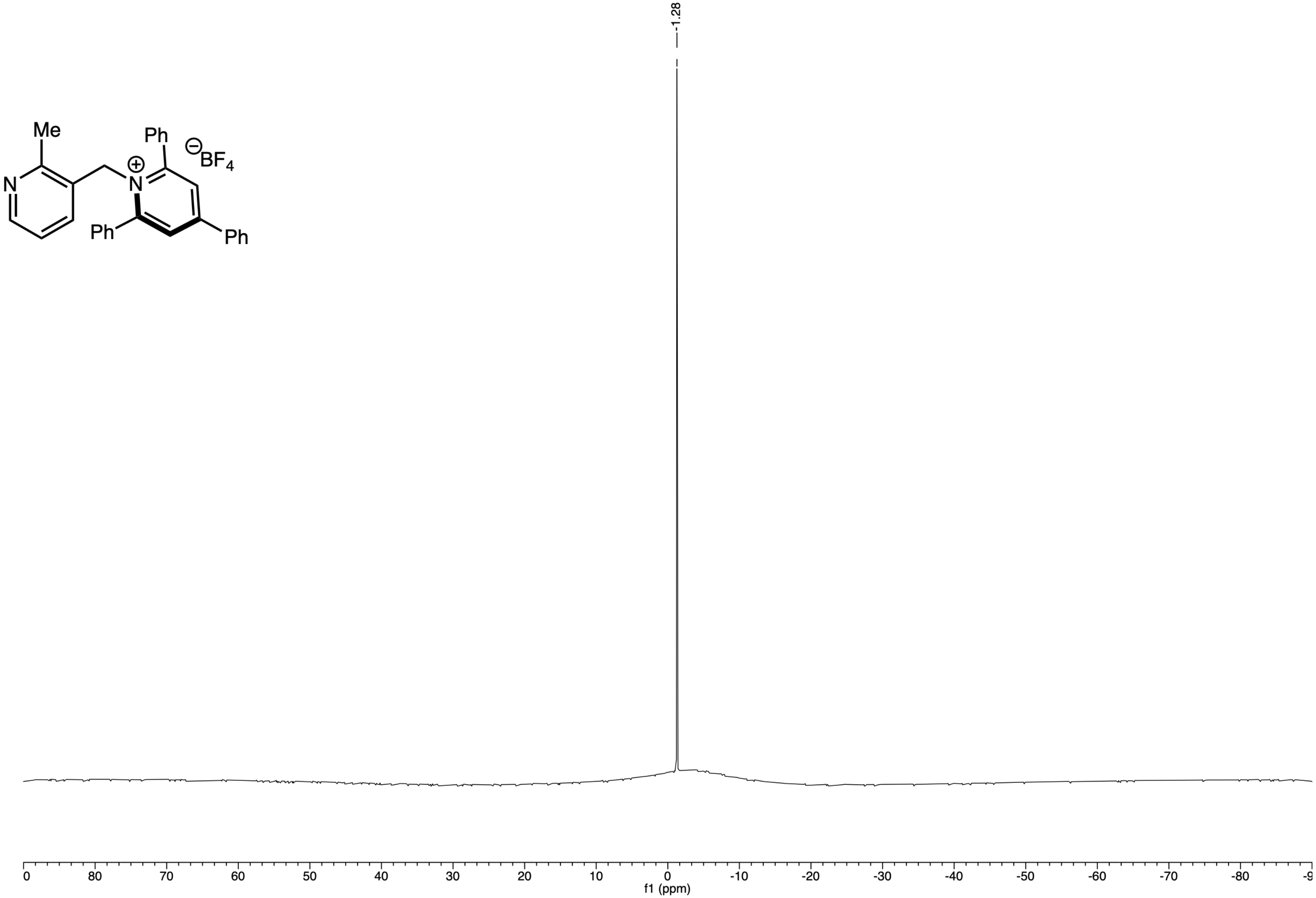

$^1H$ NMR (500 MHz, DMSO-$d_6$) spectrum of 1-((5-methylpyridin-3-yl)methyl)-2,4,6-triphenylpyridin-1-ium tetrafluoroborate (**1e**)

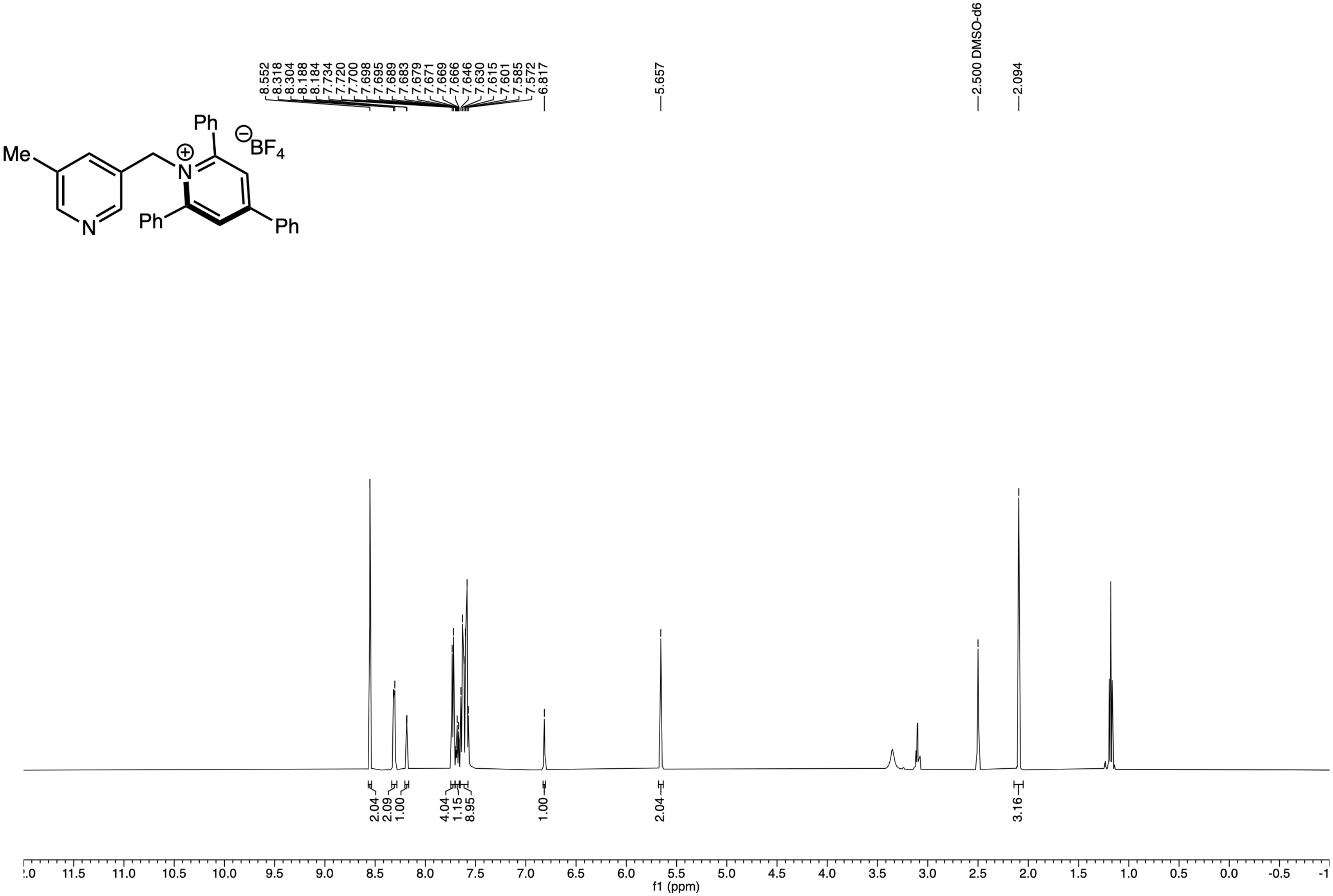

### $^{13}C$ NMR (126 MHz, DMSO-$d_6$) spectrum of 1-((5-methylpyridin-3-yl)methyl)-2,4,6-triphenylpyridin-1-ium tetrafluoroborate (**1e**)

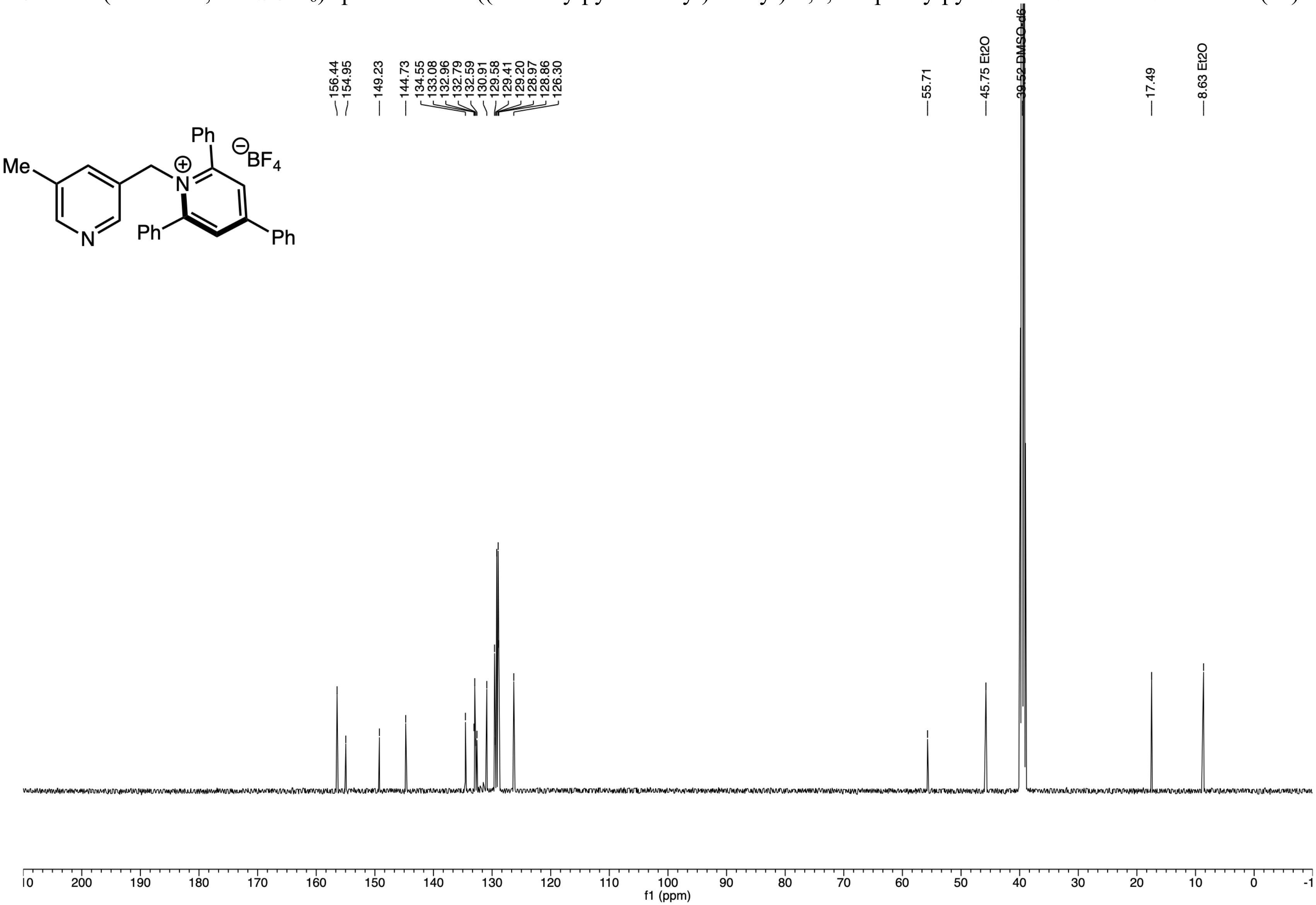

$^{19}F$ NMR (376 MHz, DMSO-$d_6$) spectrum of 1-((5-methylpyridin-3-yl)methyl)-2,4,6-triphenylpyridin-1-ium tetrafluoroborate (**1e**)

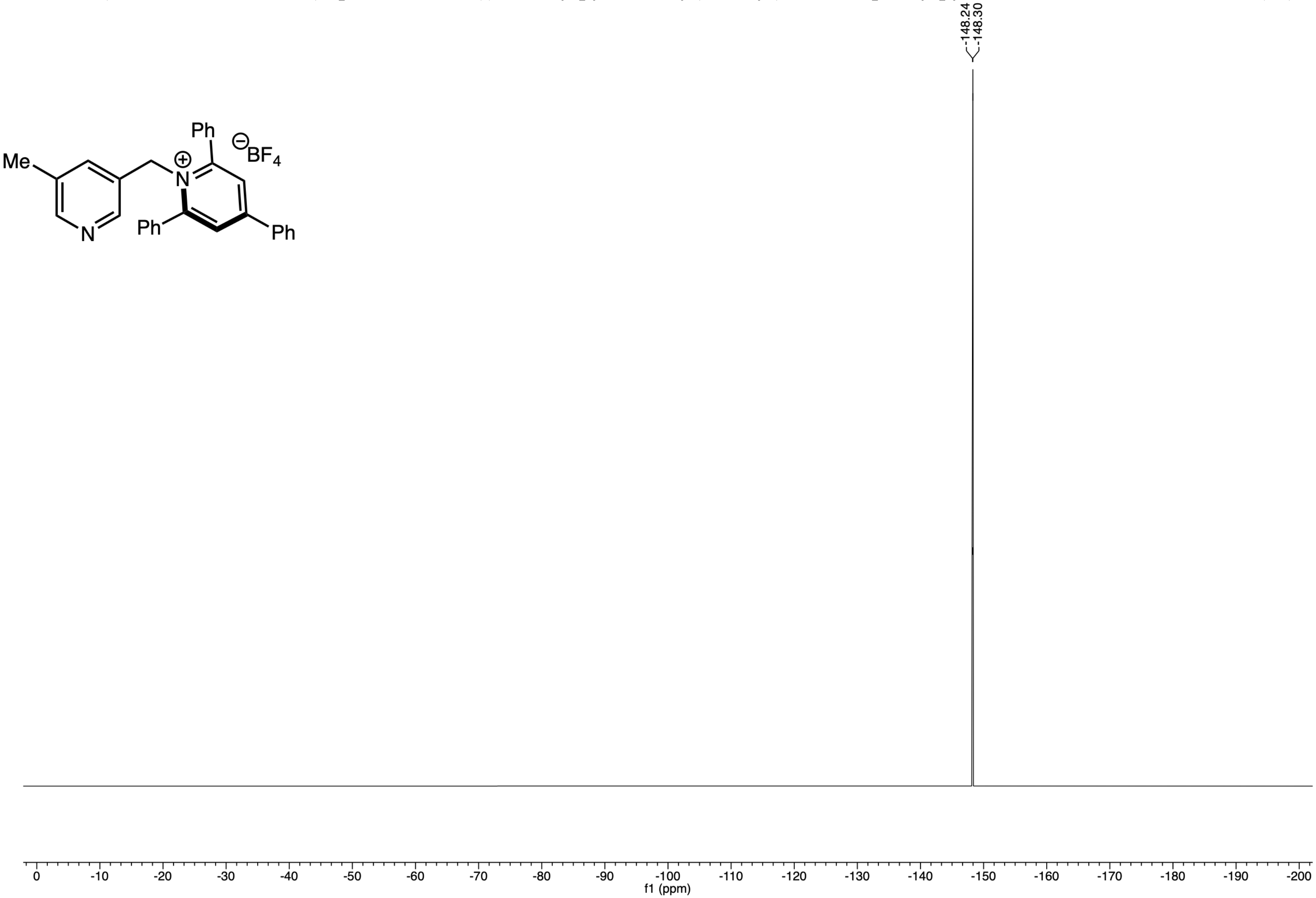

$^{11}B$ NMR (160 MHz, DMSO-$d_6$) spectrum of 1-((5-methylpyridin-3-yl)methyl)-2,4,6-triphenylpyridin-1-ium tetrafluoroborate (**1e**)

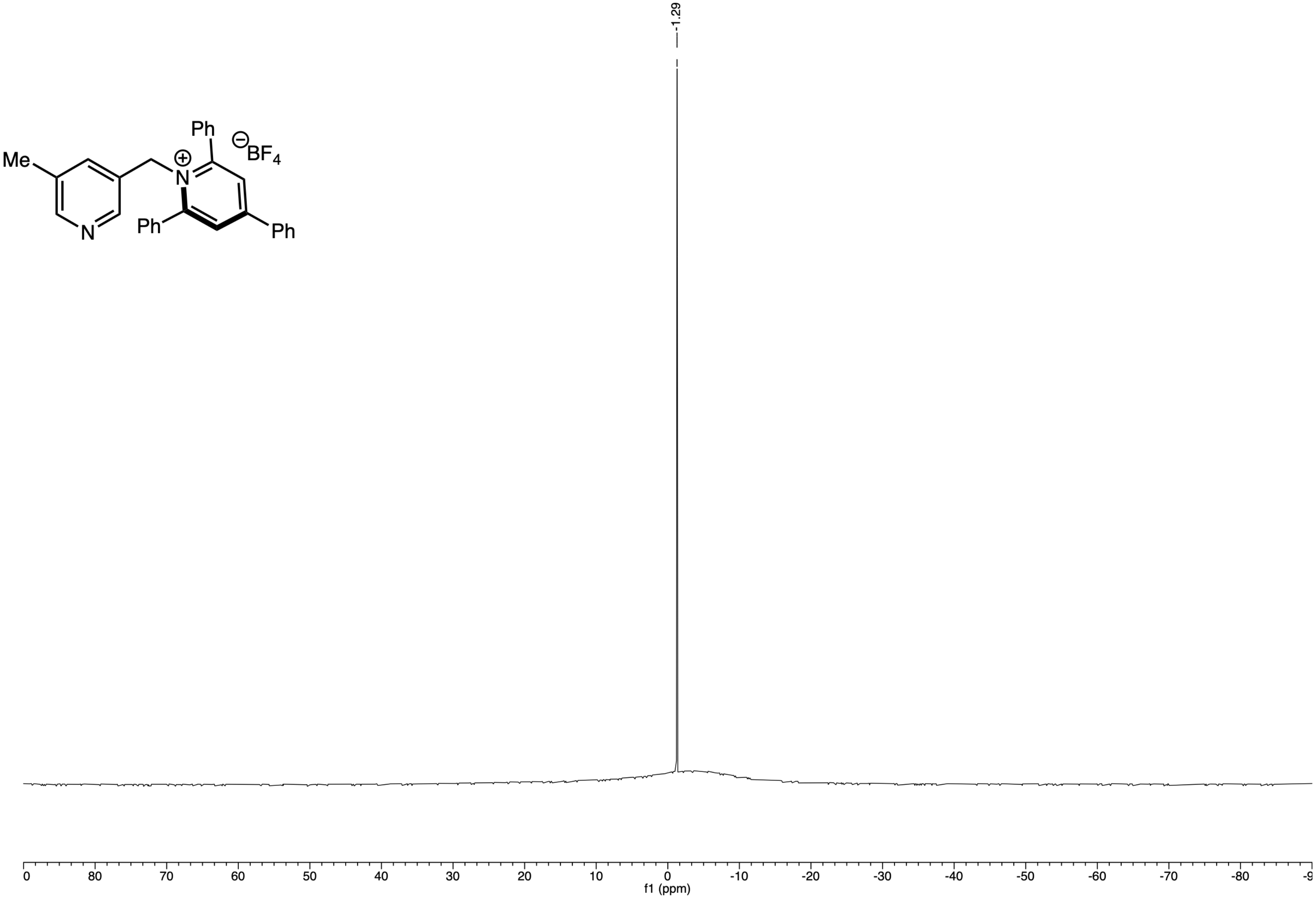

$^1H$ NMR (500 MHz, DMSO-$d_6$) spectrum of 1-((6-methylpyridin-3-yl)methyl)-2,4,6-triphenylpyridin-1-ium tetrafluoroborate (**1f**)

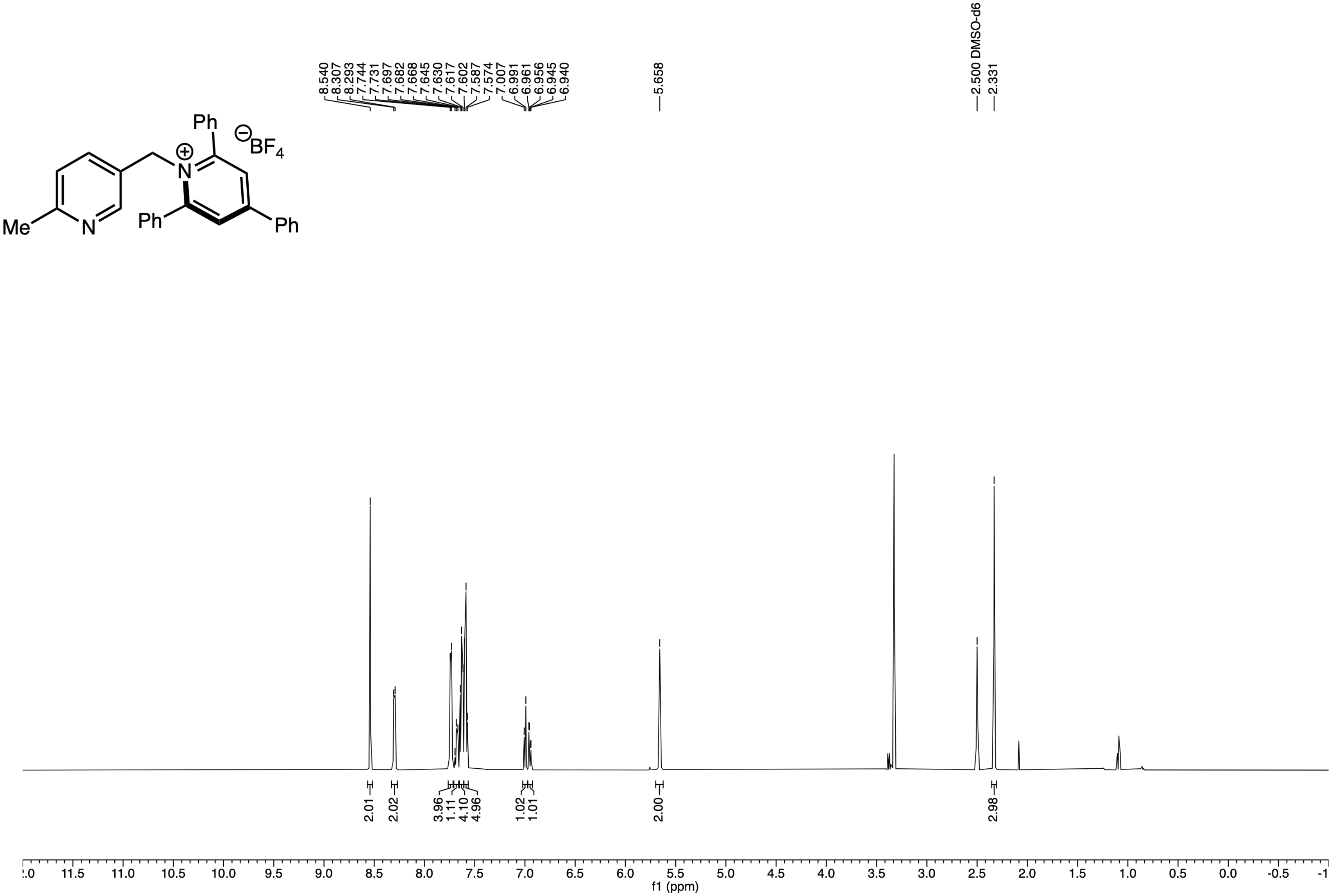

$^{13}C$ NMR (126 MHz, DMSO-$d_6$) spectrum of 1-((6-methylpyridin-3-yl)methyl)-2,4,6-triphenylpyridin-1-ium tetrafluoroborate (**1f**)

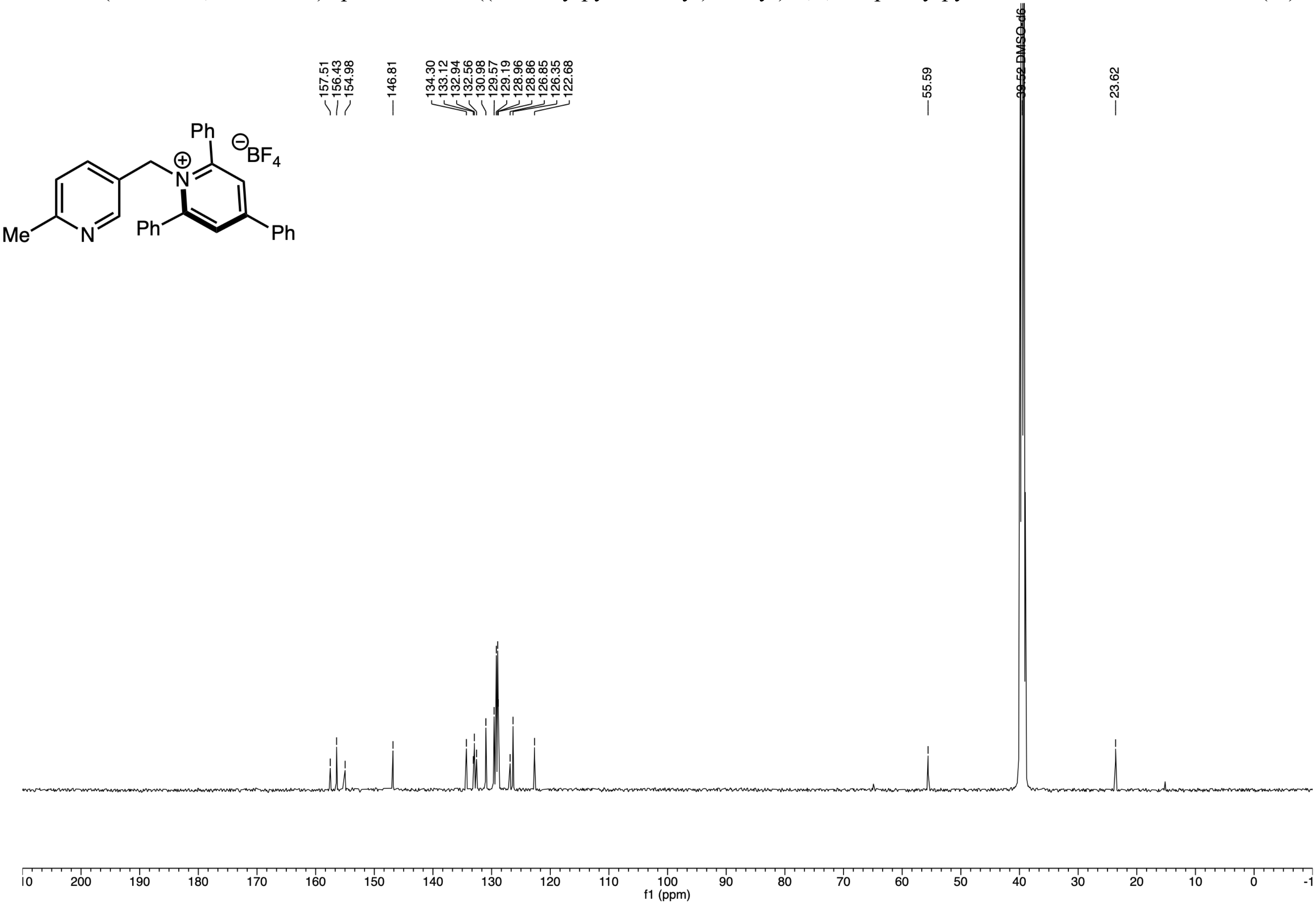

$^{19}F$ NMR (376 MHz, DMSO-$d_6$) spectrum of 1-((6-methylpyridin-3-yl)methyl)-2,4,6-triphenylpyridin-1-ium tetrafluoroborate (**1f**)

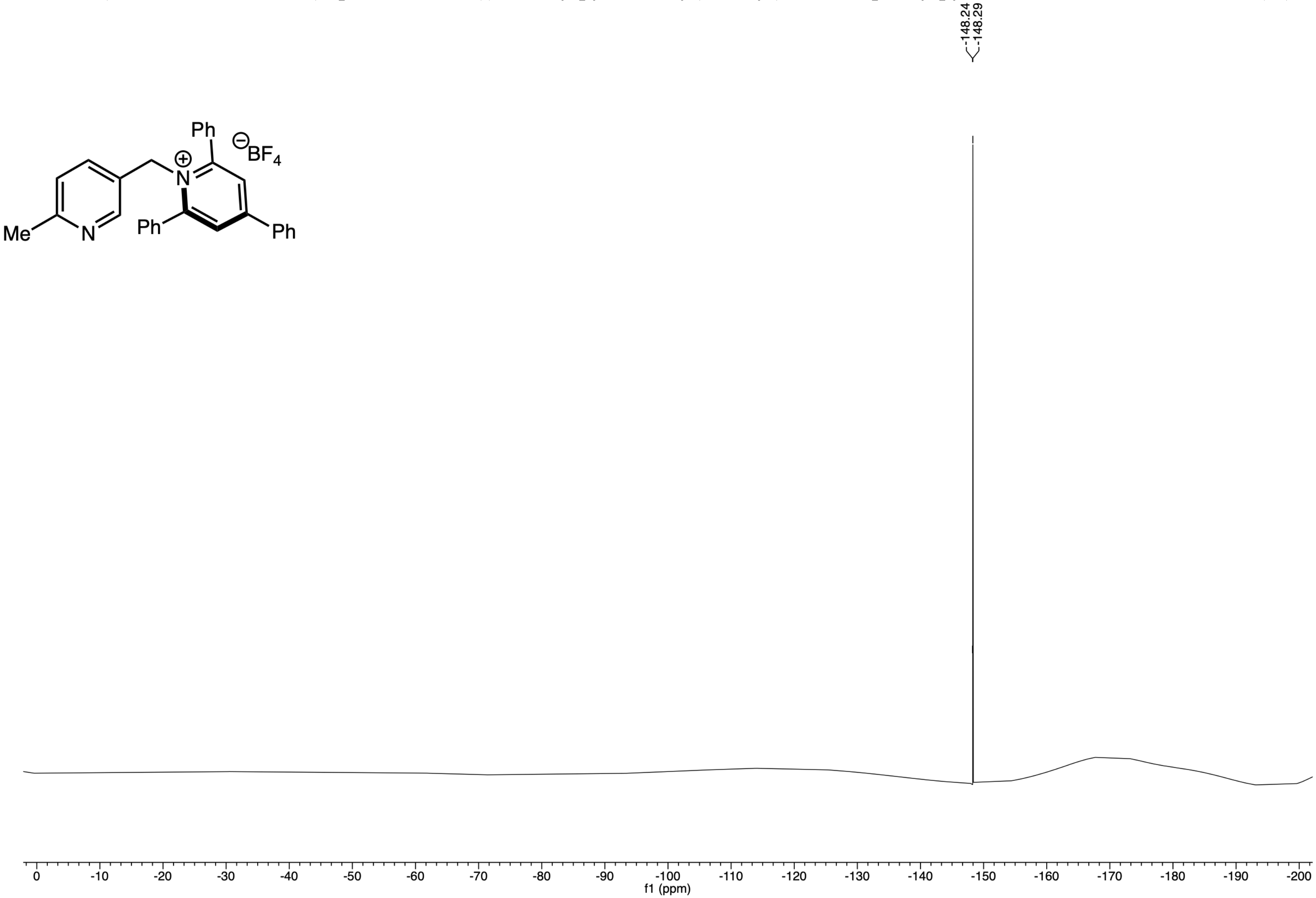

$^{11}B$ NMR (160 MHz, DMSO-$d_6$) spectrum of 1-((6-methylpyridin-3-yl)methyl)-2,4,6-triphenylpyridin-1-ium tetrafluoroborate (**1f**)

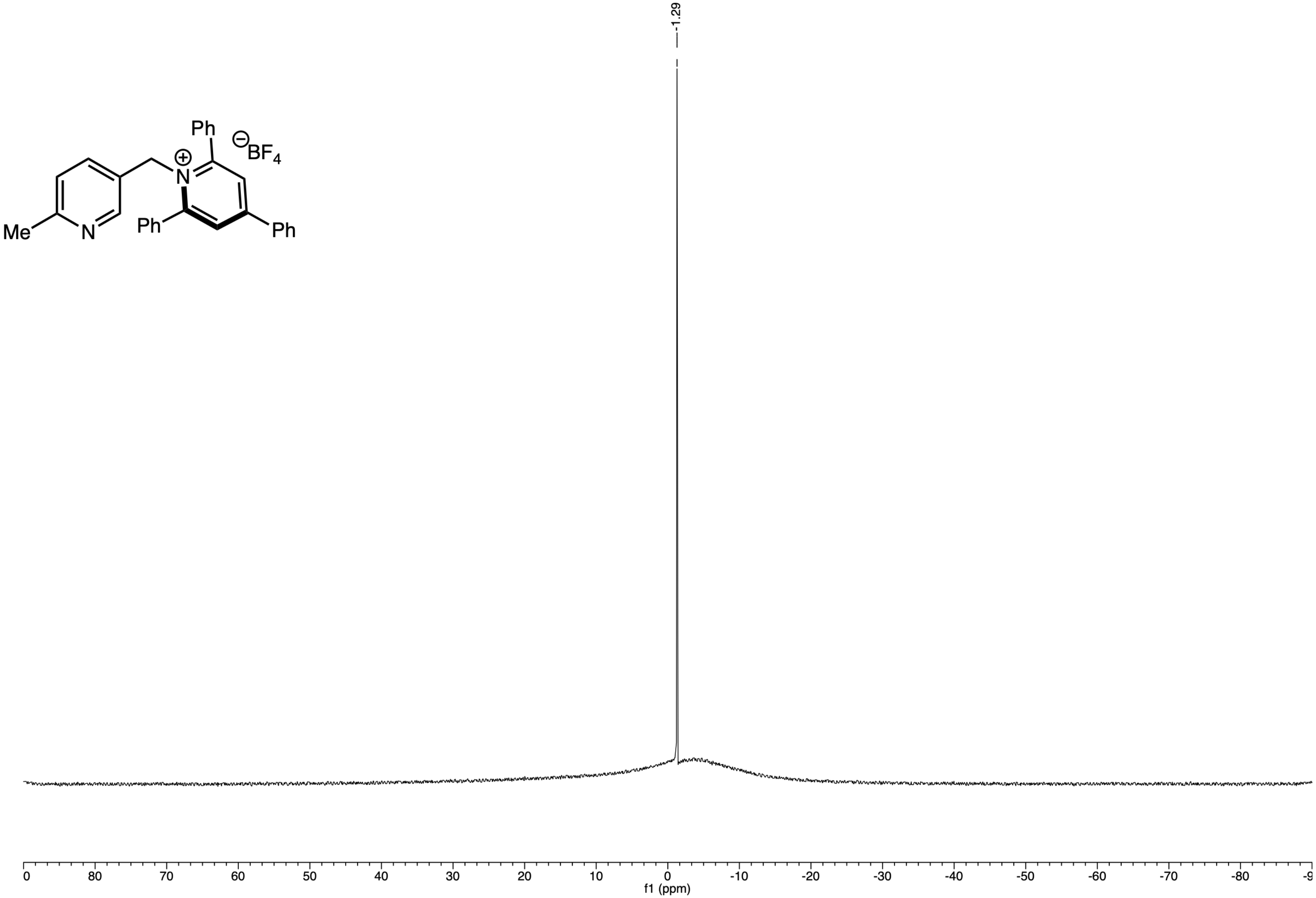

### $^1H$ NMR (500 MHz, DMSO-$d_6$) spectrum of 2,4,6-triphenyl-1-(pyridin-4-ylmethyl)pyridin-1-ium tetrafluoroborate (**1g**)

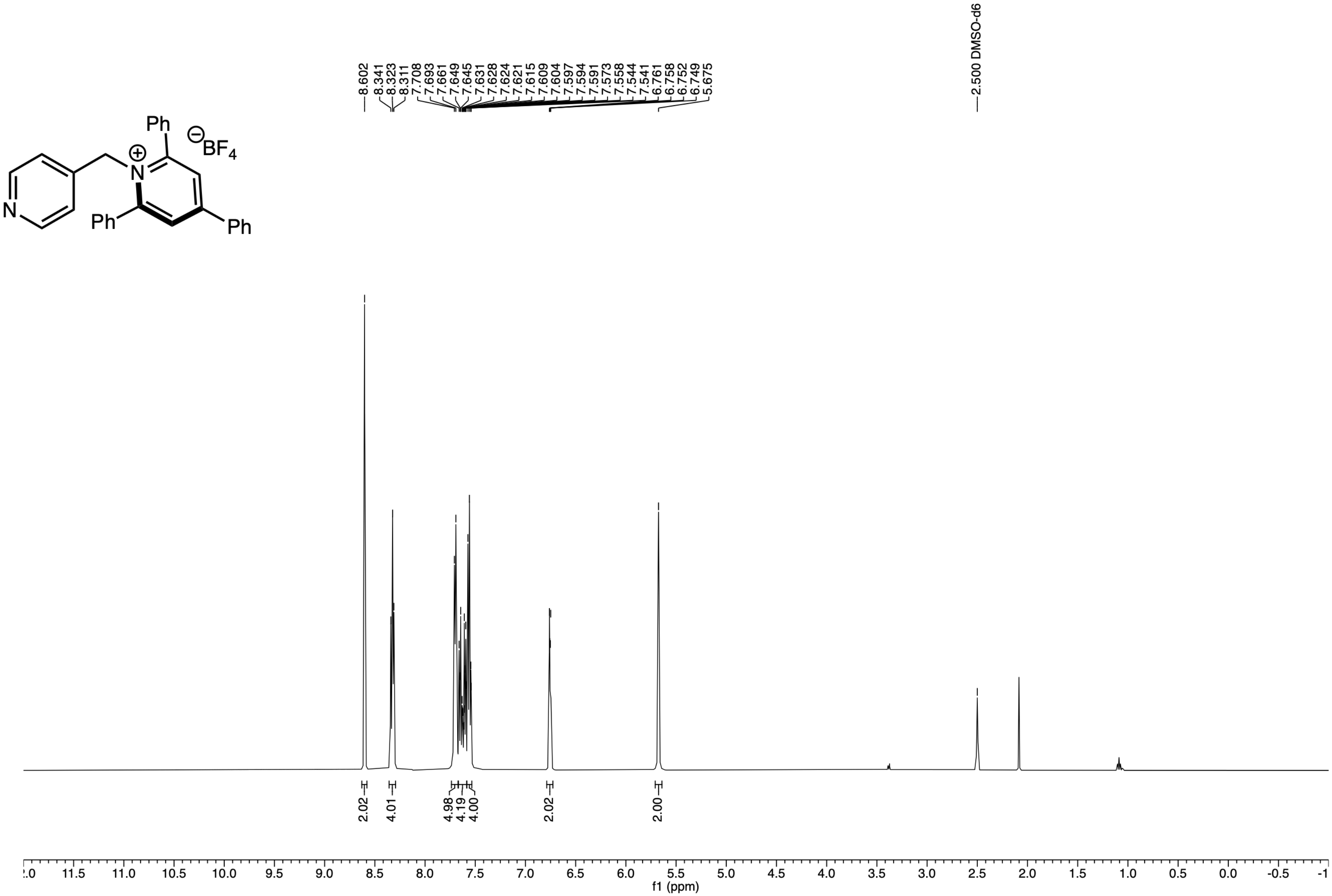

$^{13}C$ NMR (126 MHz, DMSO-$d_6$) spectrum of 2,4,6-triphenyl-1-(pyridin-4-ylmethyl)pyridin-1-ium tetrafluoroborate (**1g**)

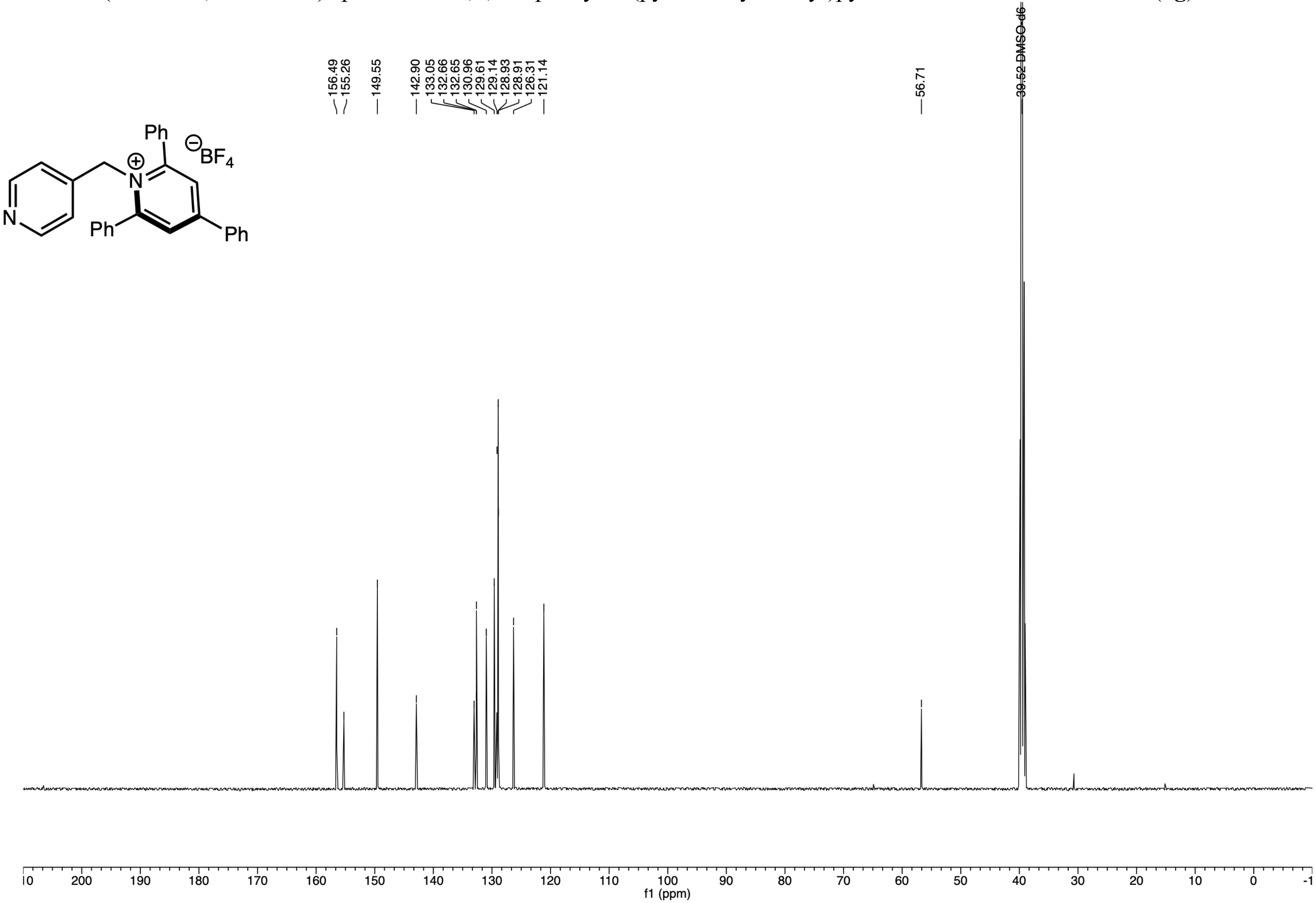

$^{19}F$ NMR (376 MHz, DMSO-$d_6$) spectrum of 2,4,6-triphenyl-1-(pyridin-4-ylmethyl)pyridin-1-ium tetrafluoroborate (**1g**)

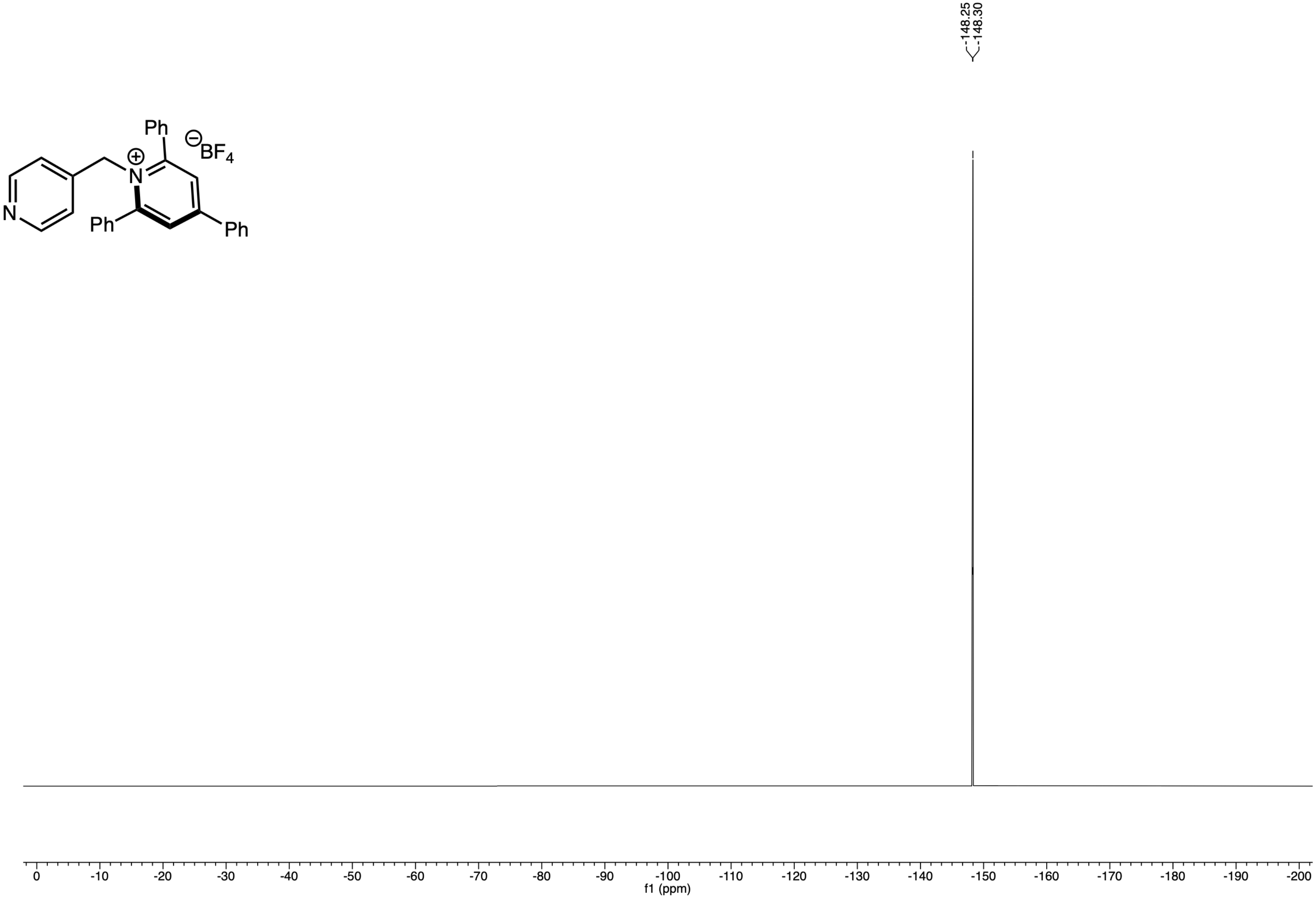

$^{11}B$ NMR (160 MHz, DMSO-$d_6$) spectrum of 2,4,6-triphenyl-1-(pyridin-4-ylmethyl)pyridin-1-ium tetrafluoroborate (**1g**)

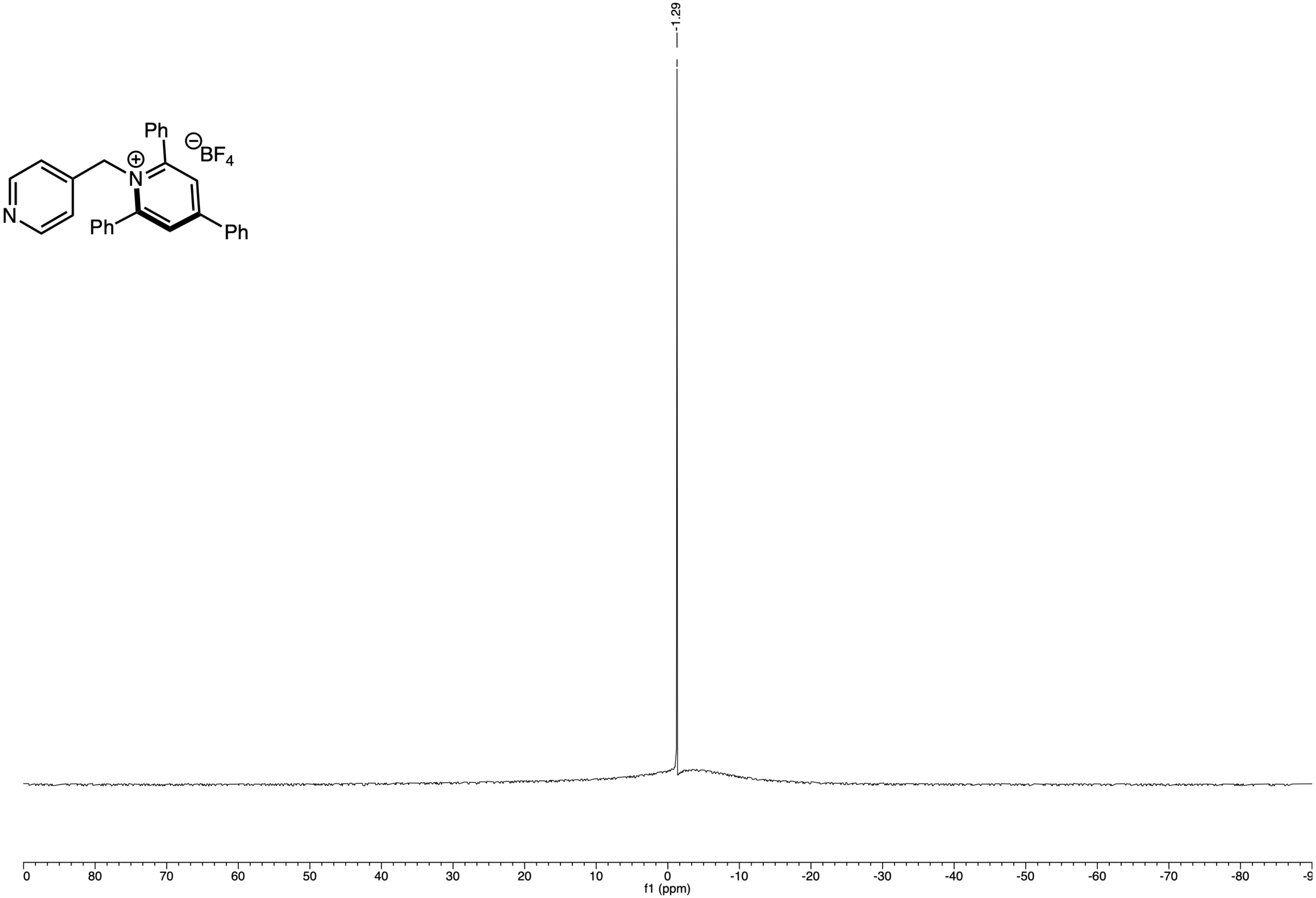

$^1H$ NMR (500 MHz, DMSO-$d_6$) spectrum of 1-((2-methylpyridin-4-yl)methyl)-2,4,6-triphenylpyridin-1-ium tetrafluoroborate (**1h**)

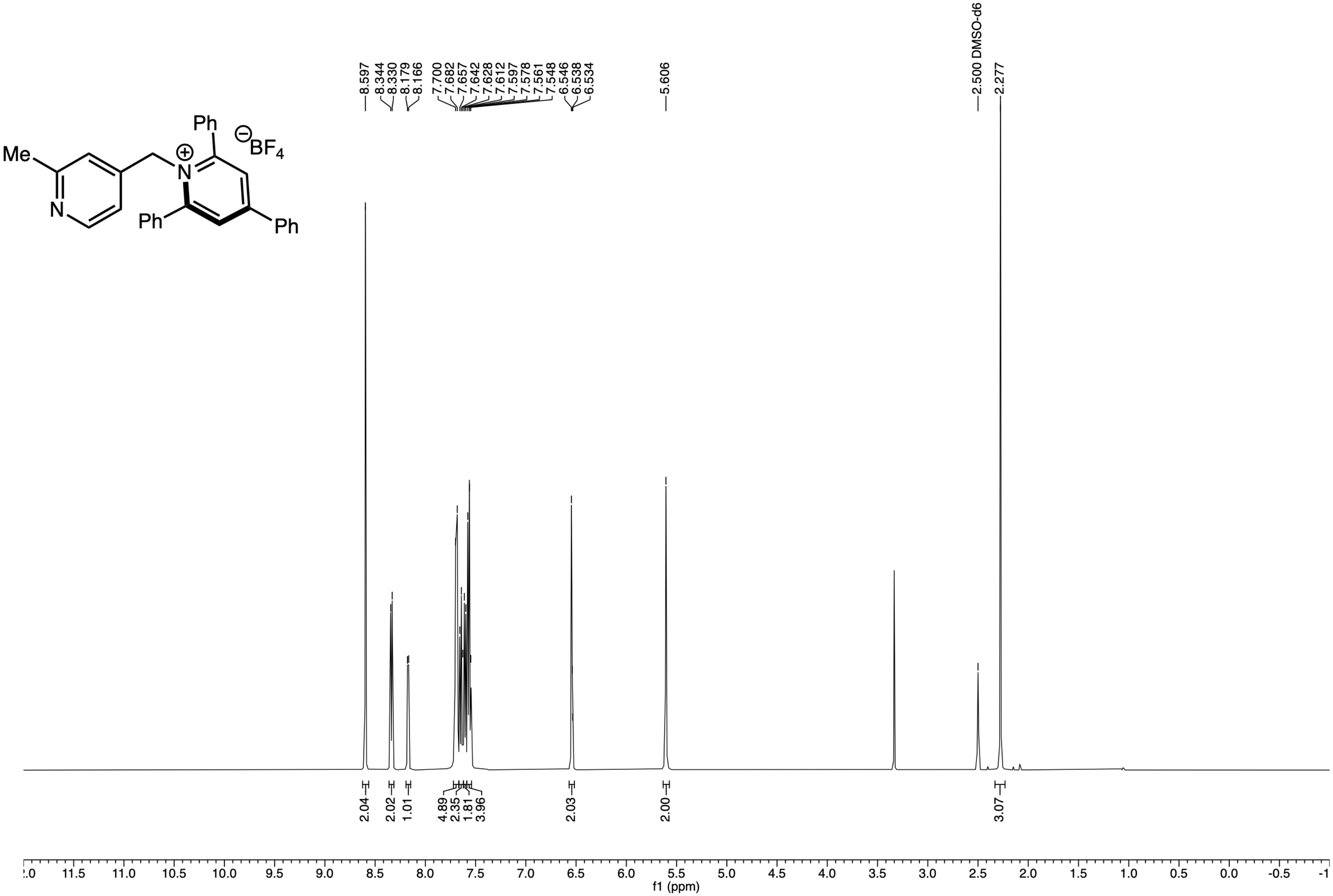

$^{13}C$ NMR (126 MHz, DMSO-$d_6$) spectrum of 1-((2-methylpyridin-4-yl)methyl)-2,4,6-triphenylpyridin-1-ium tetrafluoroborate (**1h**)

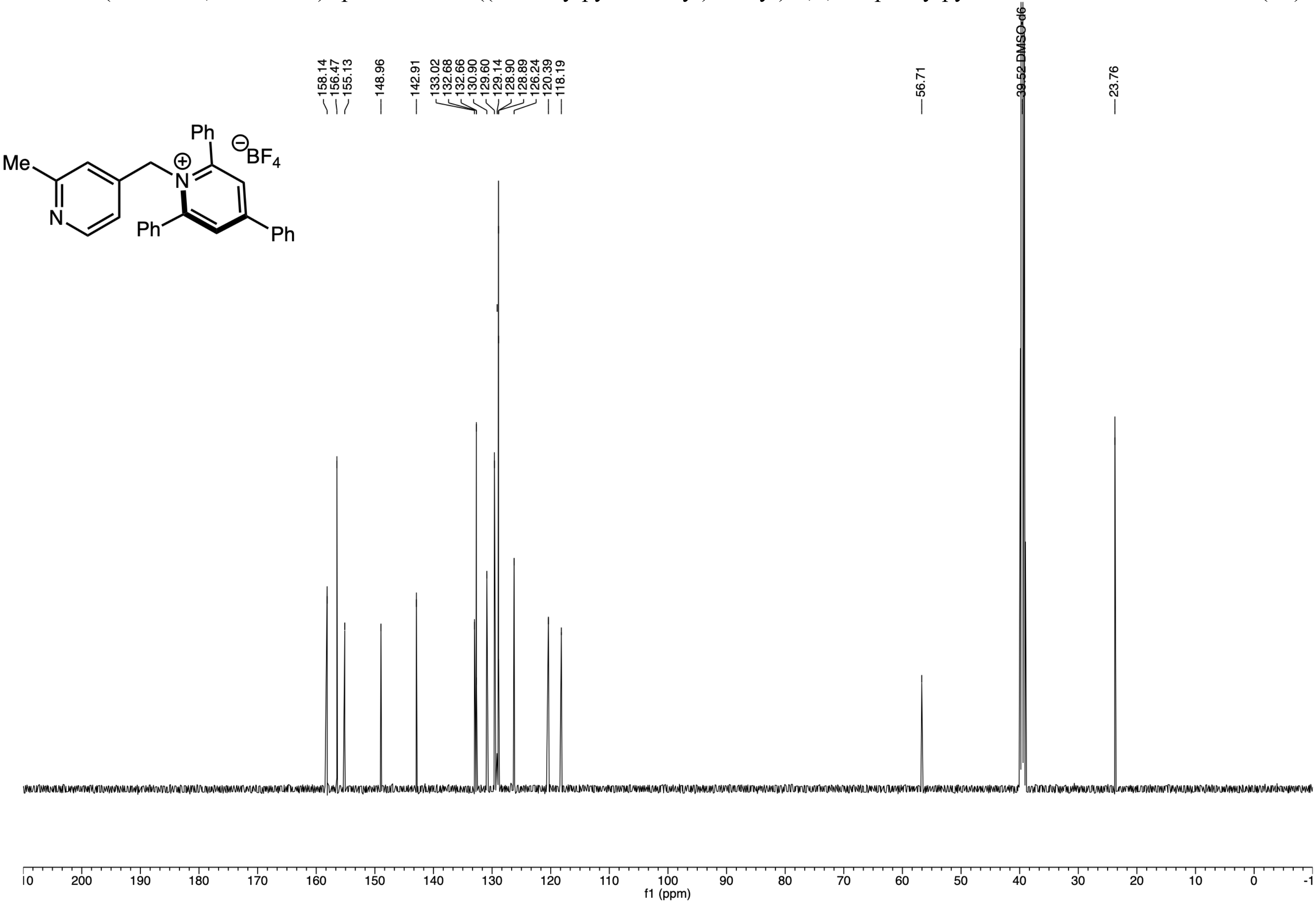

$^{19}F$ NMR (376 MHz, DMSO-$d_6$) spectrum of 1-((2-methylpyridin-4-yl)methyl)-2,4,6-triphenylpyridin-1-ium tetrafluoroborate (**1h**)

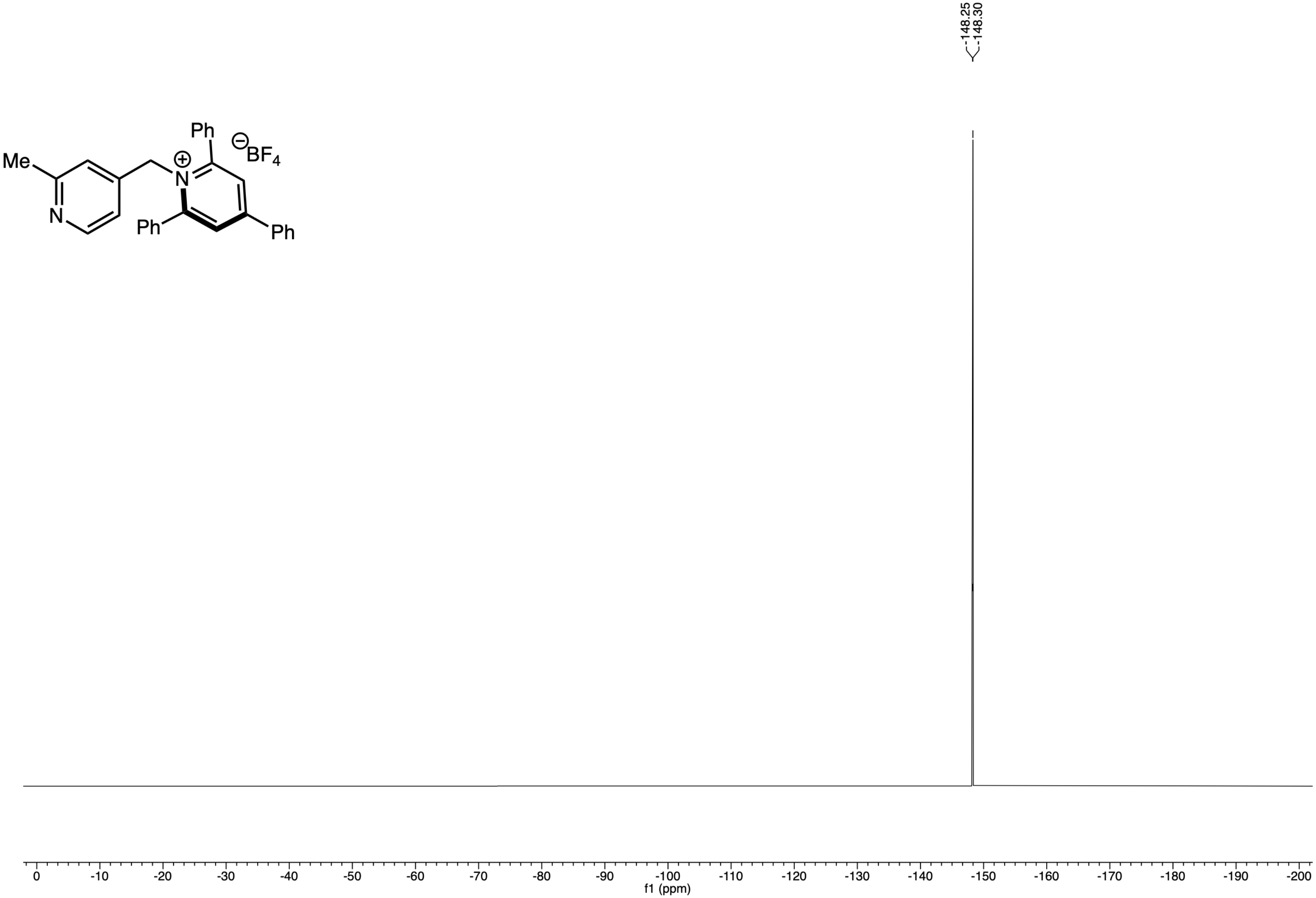

$^{11}B$ NMR (160 MHz, DMSO-$d_6$) spectrum of 1-((2-methylpyridin-4-yl)methyl)-2,4,6-triphenylpyridin-1-ium tetrafluoroborate (**1h**)

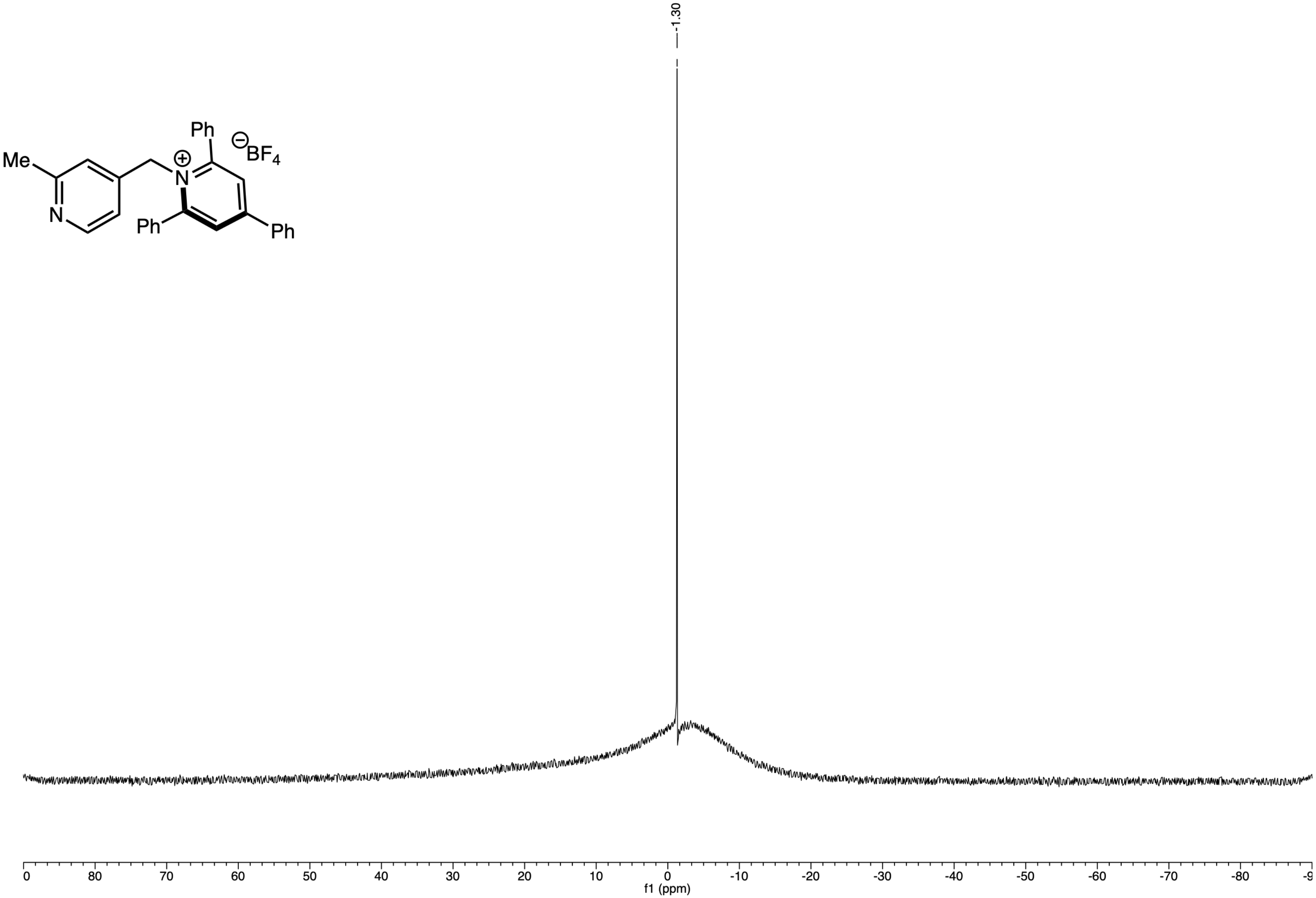

$^1H$ NMR (500 MHz, DMSO-$d_6$) spectrum of 1-((3-methylpyridin-4-yl)methyl)-2,4,6-triphenylpyridin-1-ium tetrafluoroborate (**1i**)

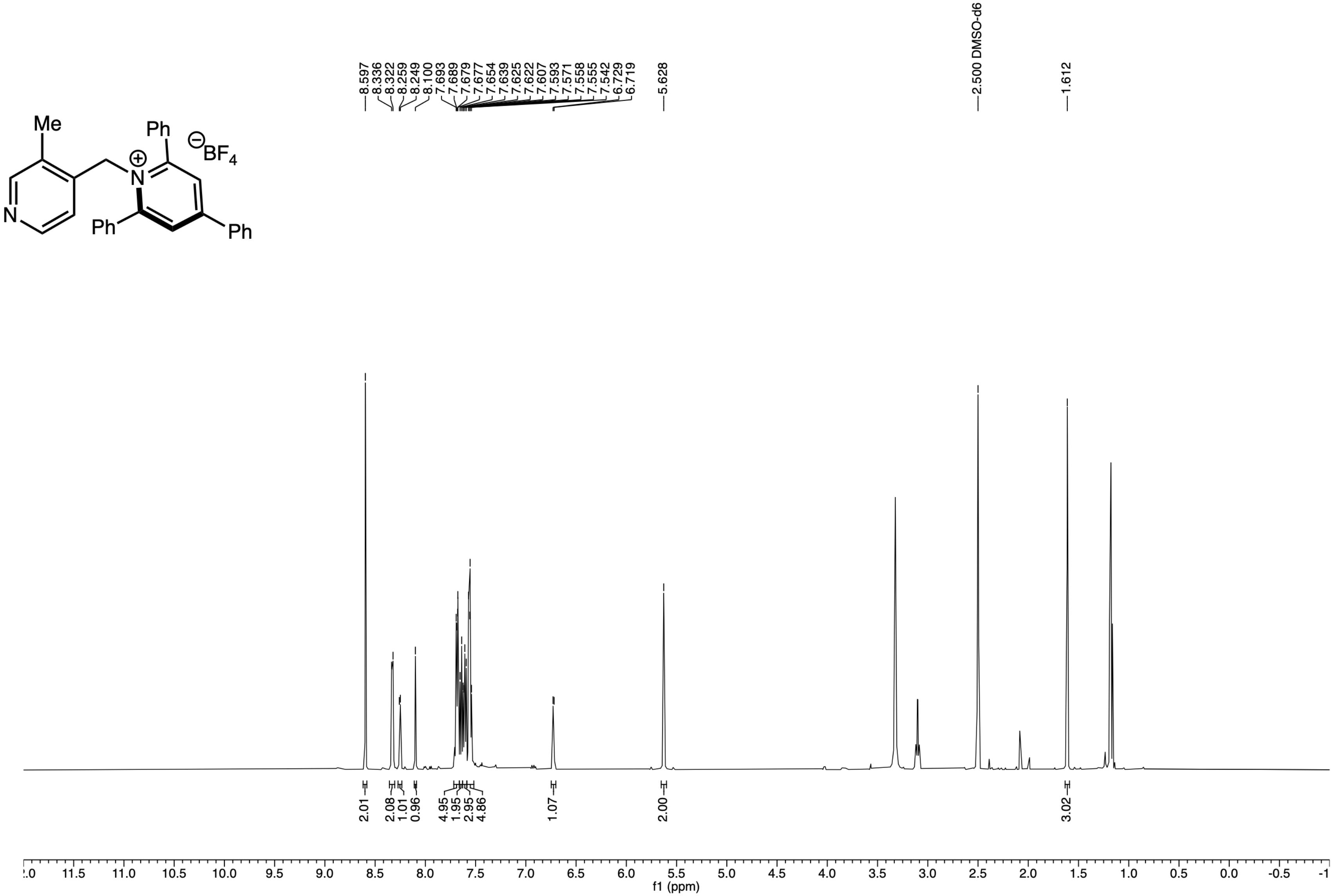

$^{13}C$ NMR (126 MHz, DMSO-$d_6$) spectrum of 1-((3-methylpyridin-4-yl)methyl)-2,4,6-triphenylpyridin-1-ium tetrafluoroborate (**1i**)

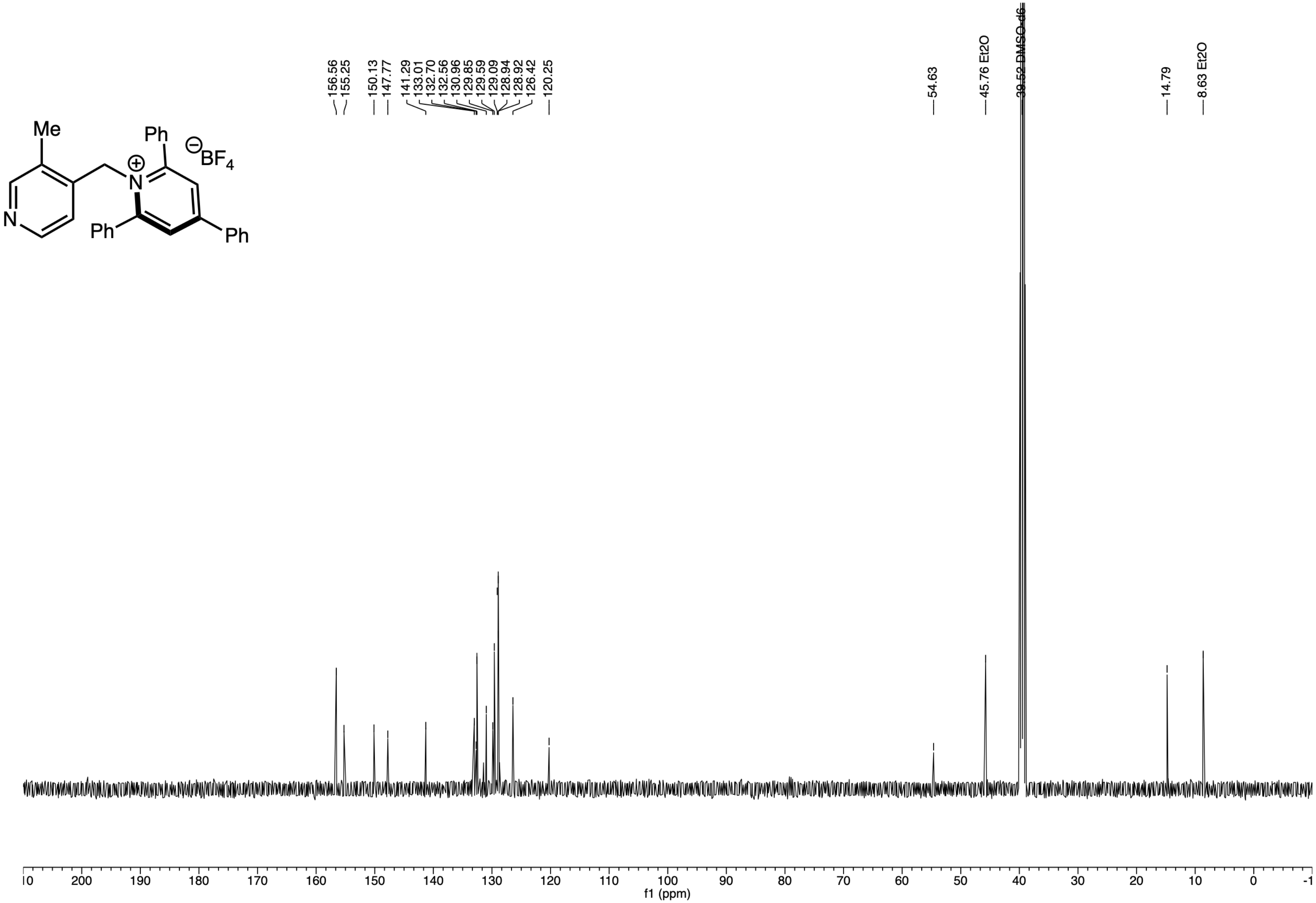

$^{19}F$ NMR (376 MHz, DMSO-$d_6$) spectrum of 1-((3-methylpyridin-4-yl)methyl)-2,4,6-triphenylpyridin-1-ium tetrafluoroborate (**1i**)

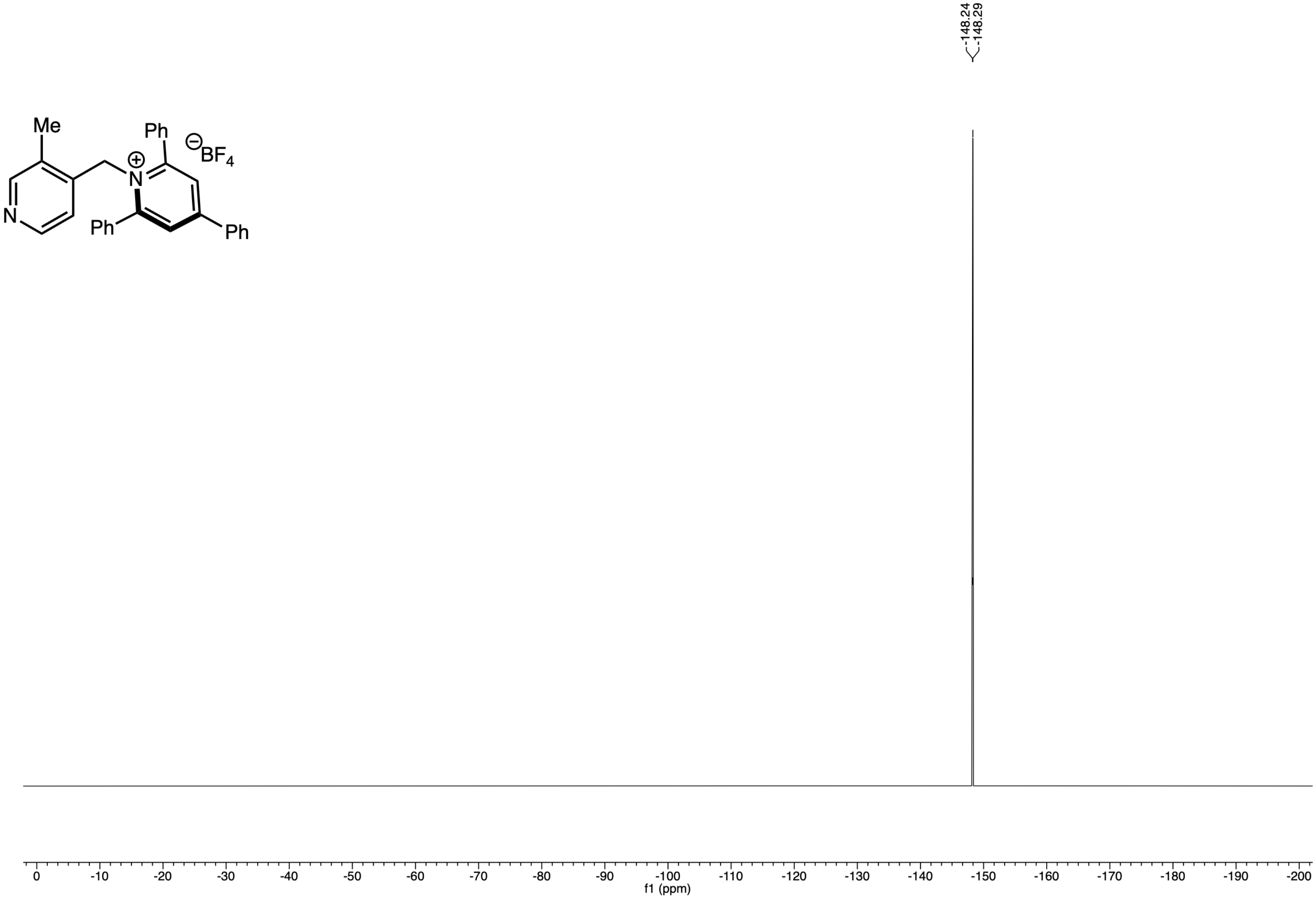

$^{11}B$ NMR (160 MHz, DMSO-$d_6$) spectrum of 1-((3-methylpyridin-4-yl)methyl)-2,4,6-triphenylpyridin-1-ium tetrafluoroborate (**1i**)

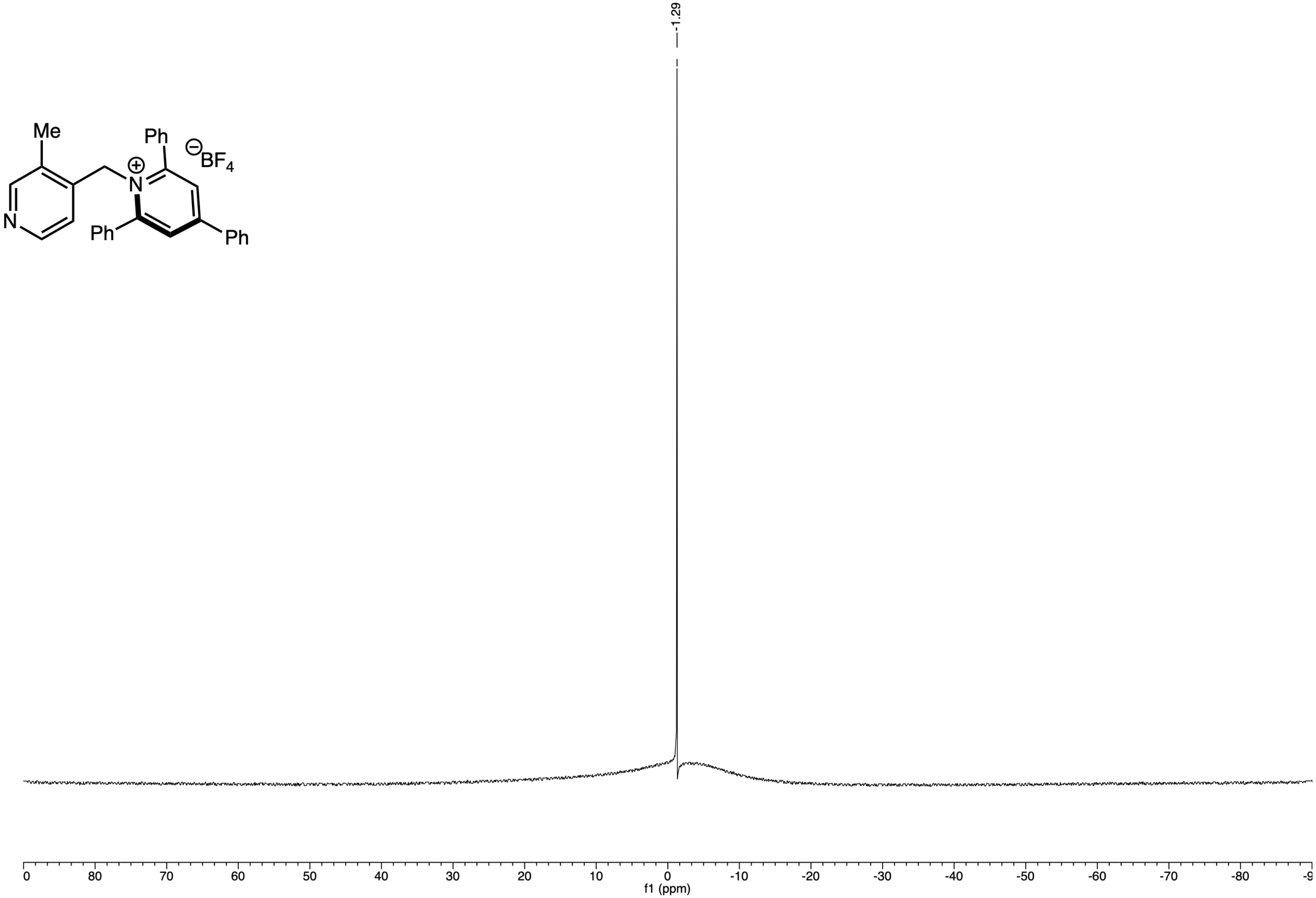

### $^1H$ NMR (500 MHz, DMSO-$d_6$) spectrum of 1-((3-fluoropyridin-4-yl)methyl)-2,4,6-triphenylpyridin-1-ium tetrafluoroborate (**1j**)

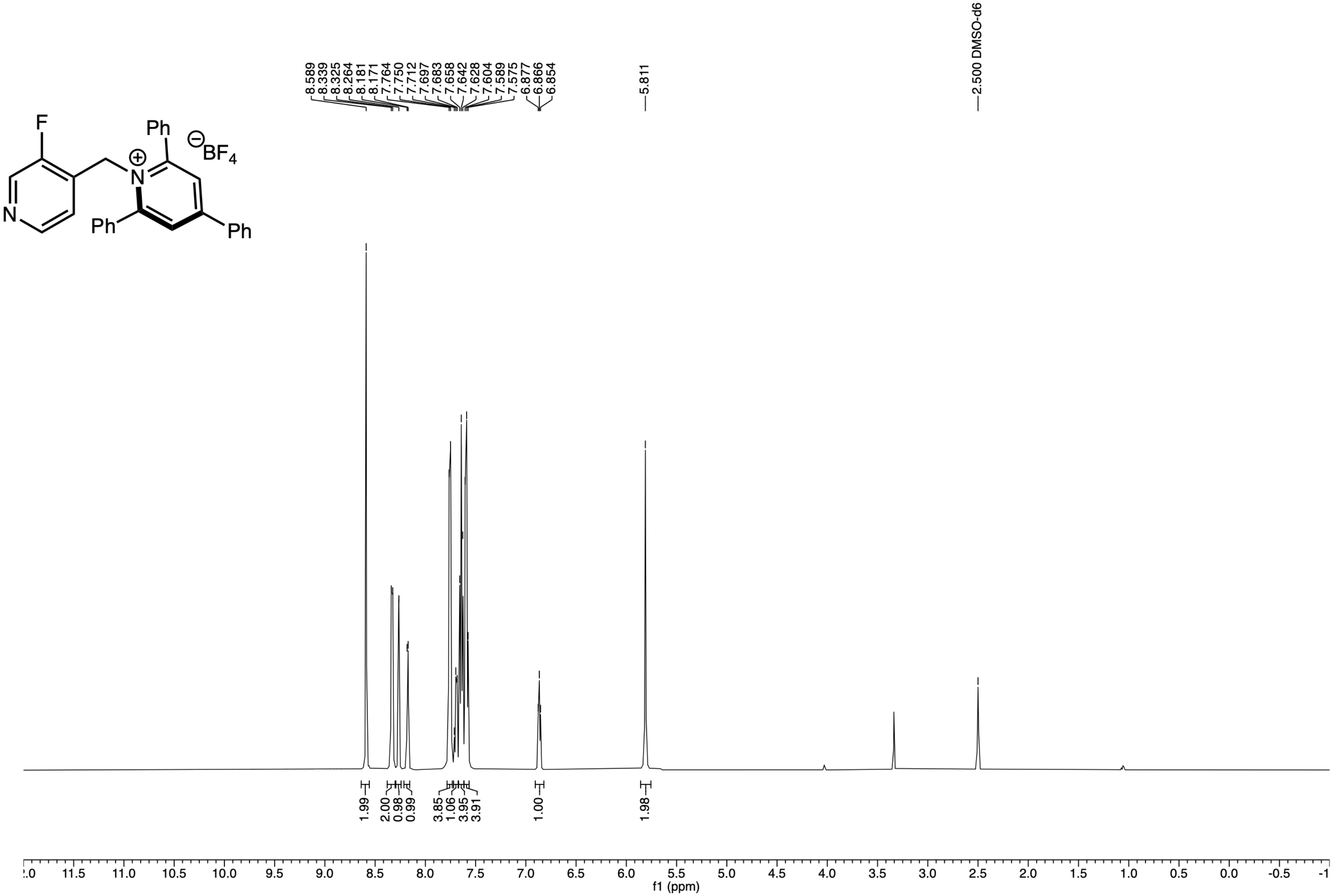

$^{13}C$ NMR (126 MHz, DMSO-$d_6$) spectrum of 1-((3-fluoropyridin-4-yl)methyl)-2,4,6-triphenylpyridin-1-ium tetrafluoroborate (**1j**)

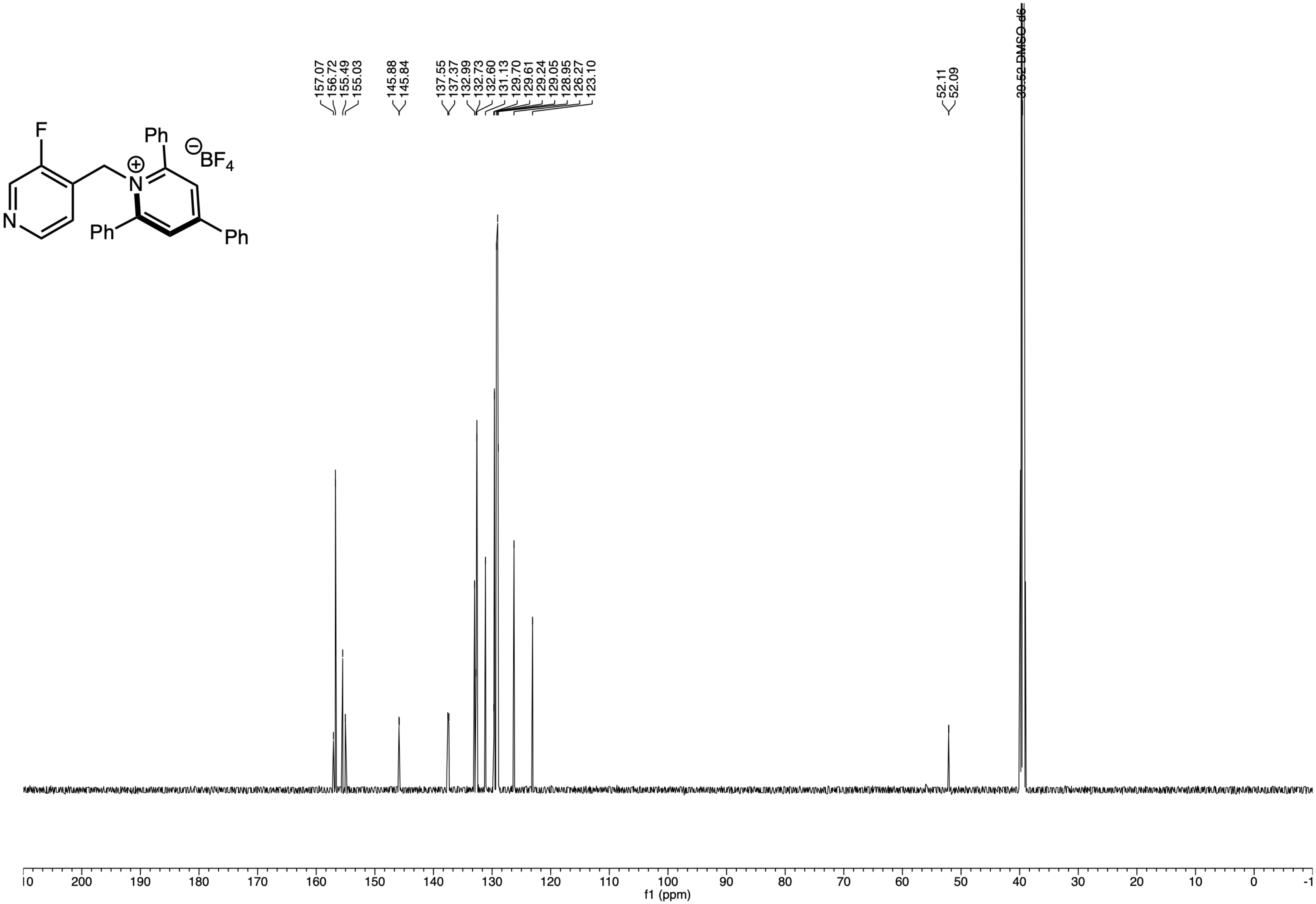

$^{19}F$ NMR (376 MHz, DMSO-$d_6$) spectrum of 1-((3-fluoropyridin-4-yl)methyl)-2,4,6-triphenylpyridin-1-ium tetrafluoroborate (**1j**)

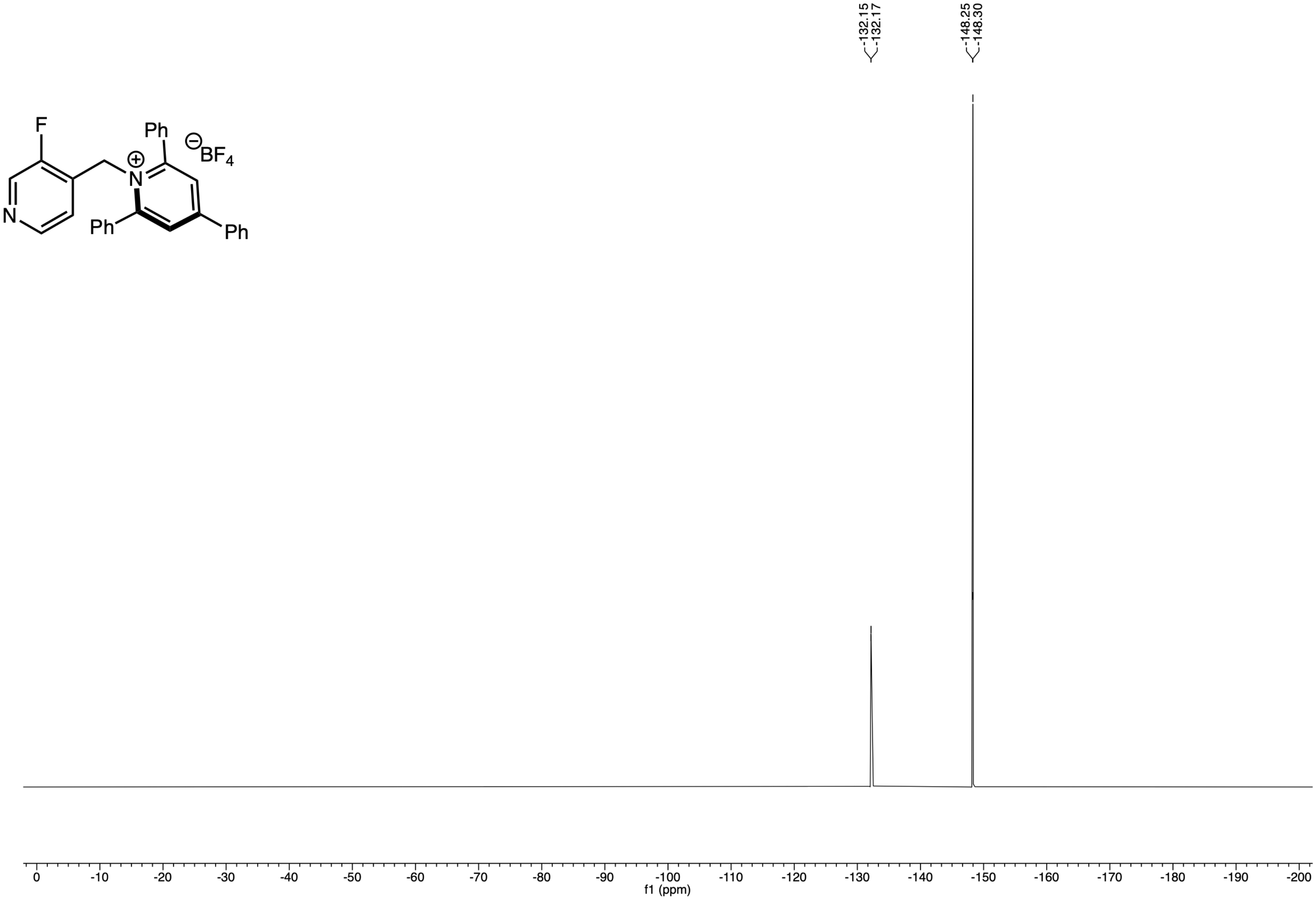

$^{11}B$ NMR (160 MHz, DMSO-$d_6$) spectrum of 1-((3-fluoropyridin-4-yl)methyl)-2,4,6-triphenylpyridin-1-ium tetrafluoroborate (**1j**)

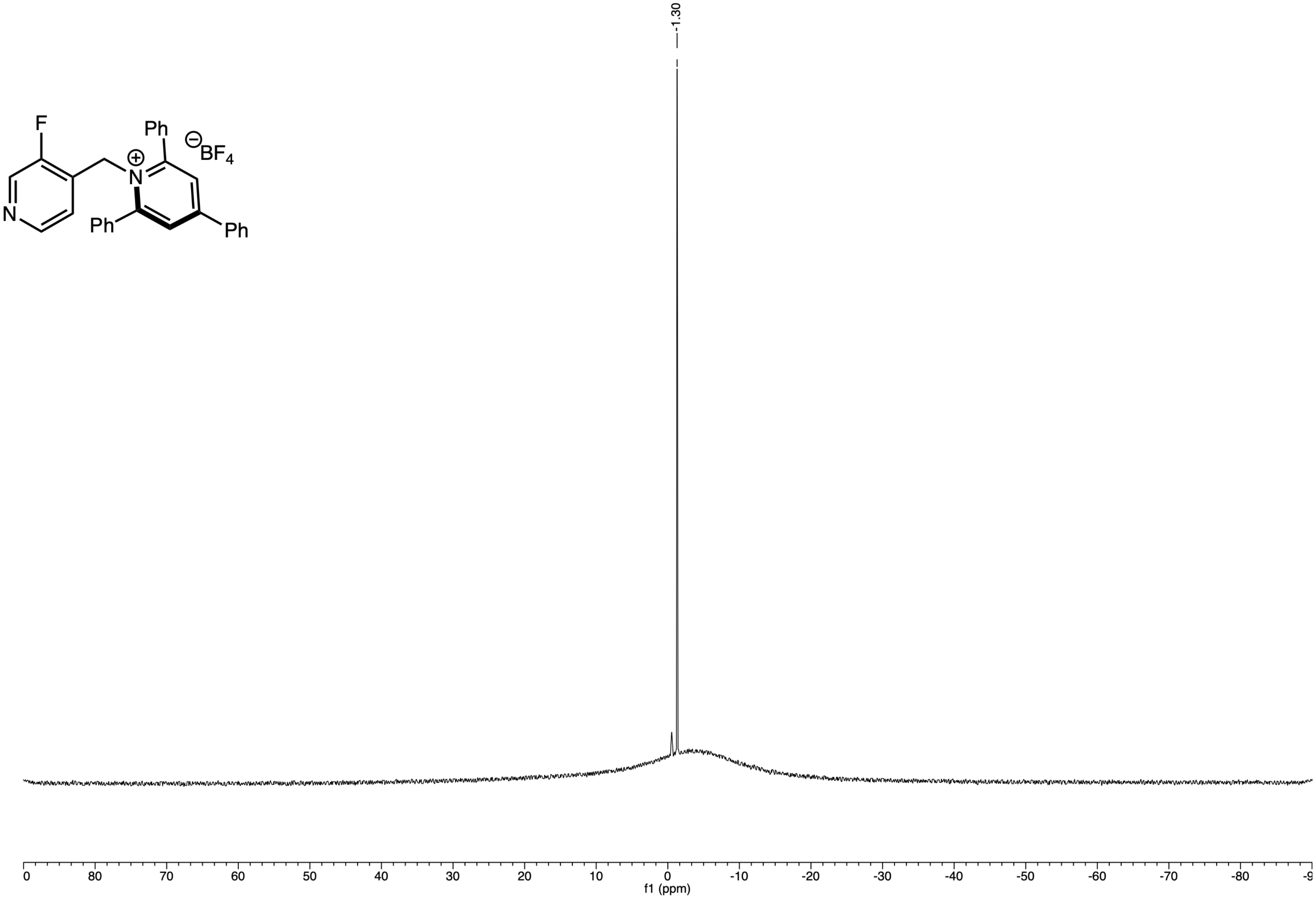

$^{1}H$ NMR (500 MHz, DMSO-$d_6$) spectrum of 2,4,6-triphenyl-1-((2-(trifluoromethyl)pyridin-4-yl)methyl)pyridin-1-ium tetrafluoroborate (**1k**)

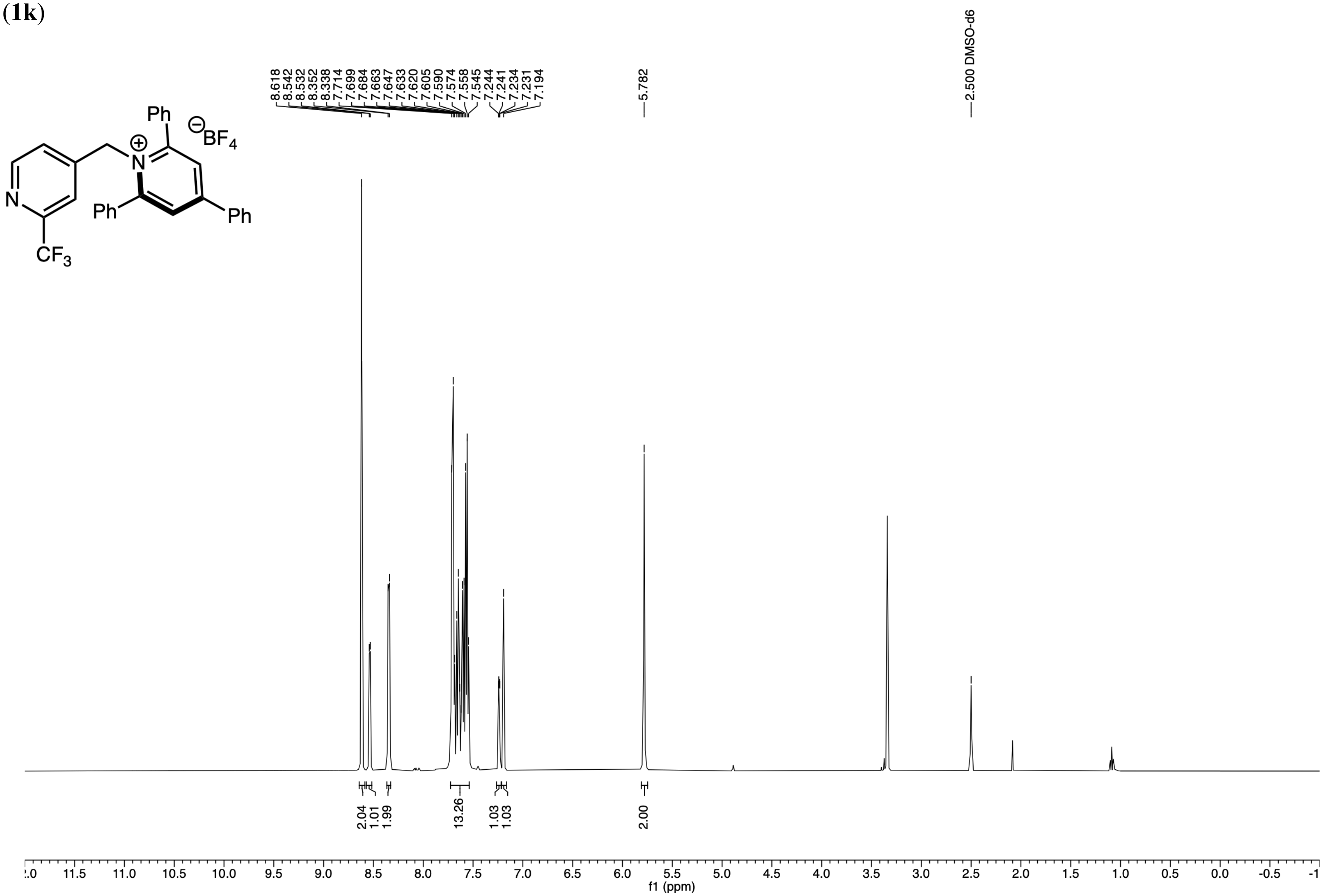

$^{13}C$ NMR (126 MHz, DMSO-$d_6$) spectrum of 2,4,6-triphenyl-1-((2-(trifluoromethyl)pyridin-4-yl)methyl)pyridin-1-ium tetrafluoroborate (**1k**)

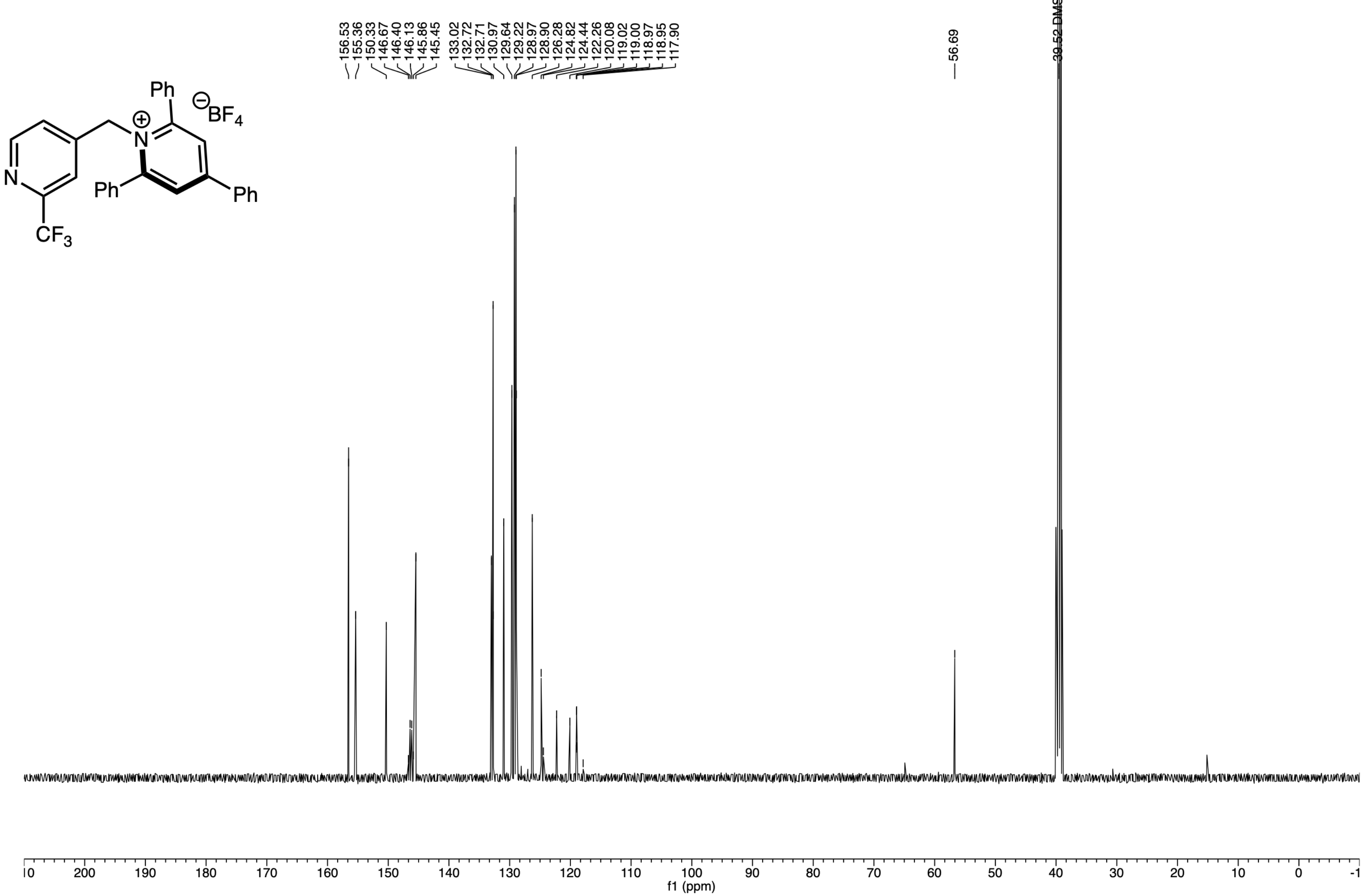

$^{19}F$ NMR (376 MHz, DMSO-$d_6$) spectrum of 2,4,6-triphenyl-1-((2-(trifluoromethyl)pyridin-4-yl)methyl)pyridin-1-ium tetrafluoroborate (**1k**)

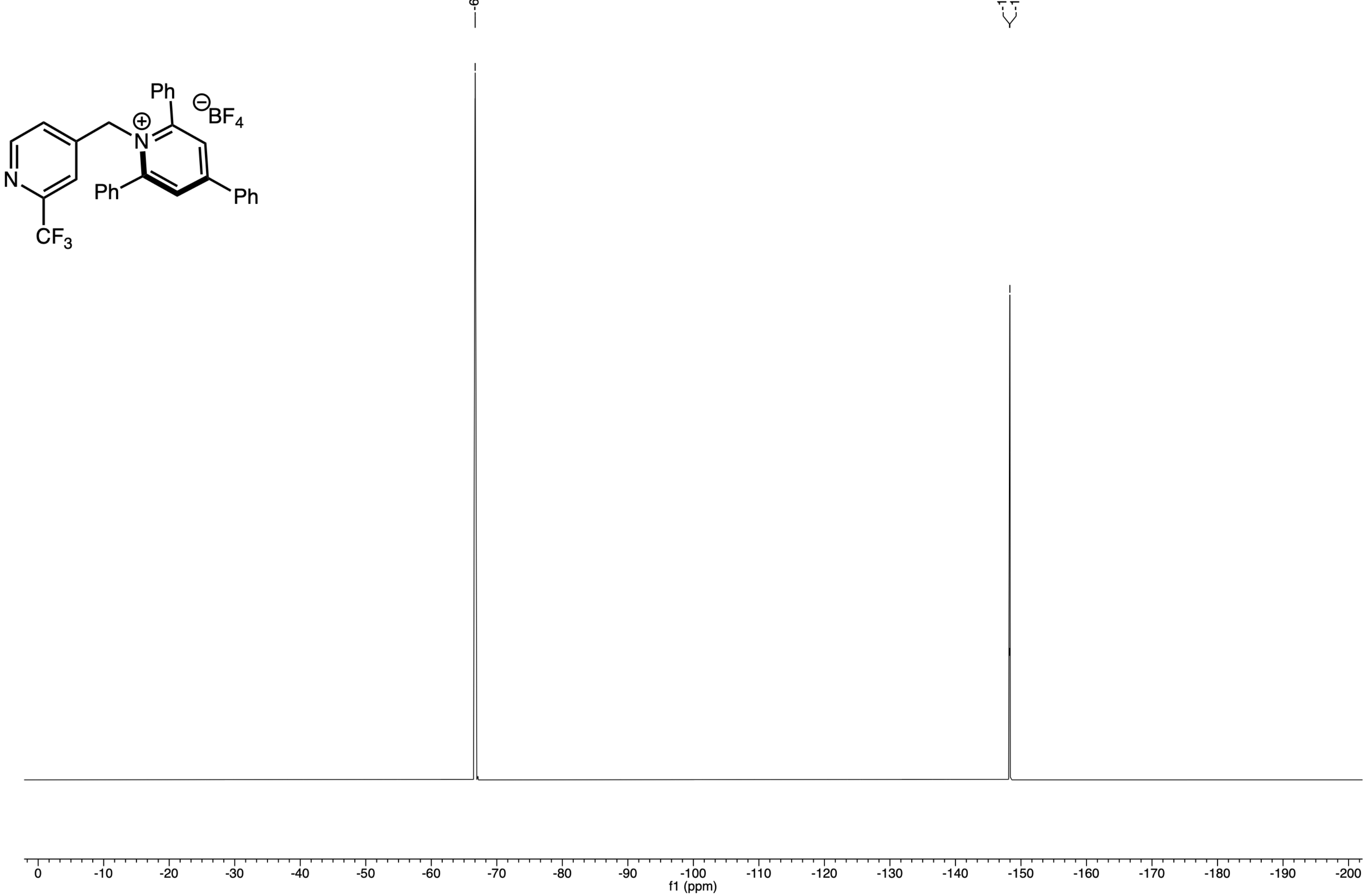

$^{11}B$ NMR (160 MHz, DMSO-$d_6$) spectrum of 2,4,6-triphenyl-1-((2-(trifluoromethyl)pyridin-4-yl)methyl)pyridin-1-ium tetrafluoroborate (**1k**)

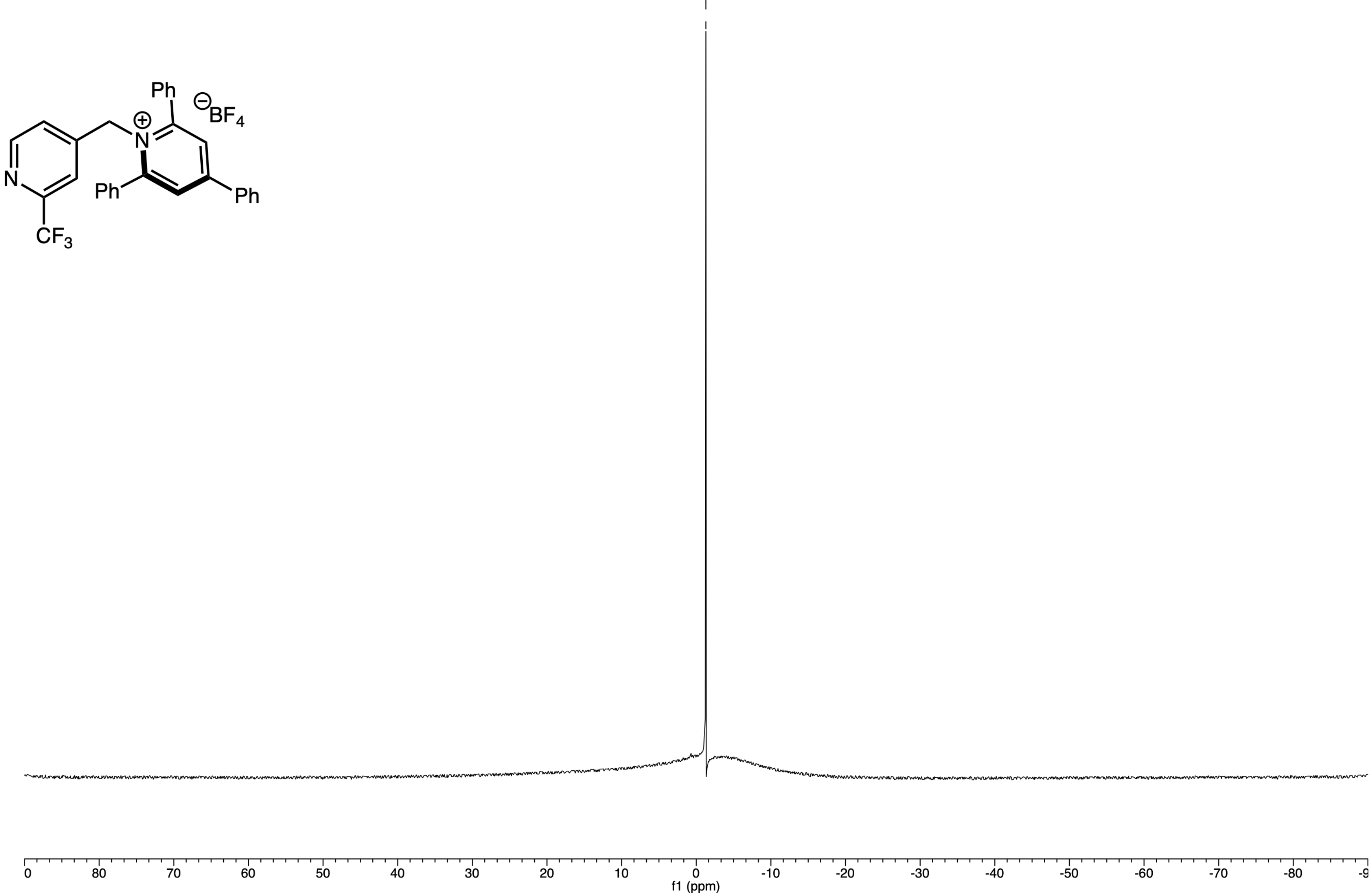

### $^1H$ NMR (500 MHz, DMSO-$d_6$) spectrum of 2,4,6-triphenyl-1-(pyridin-2-ylmethyl)pyridin-1-ium tetrafluoroborate (**1l**)

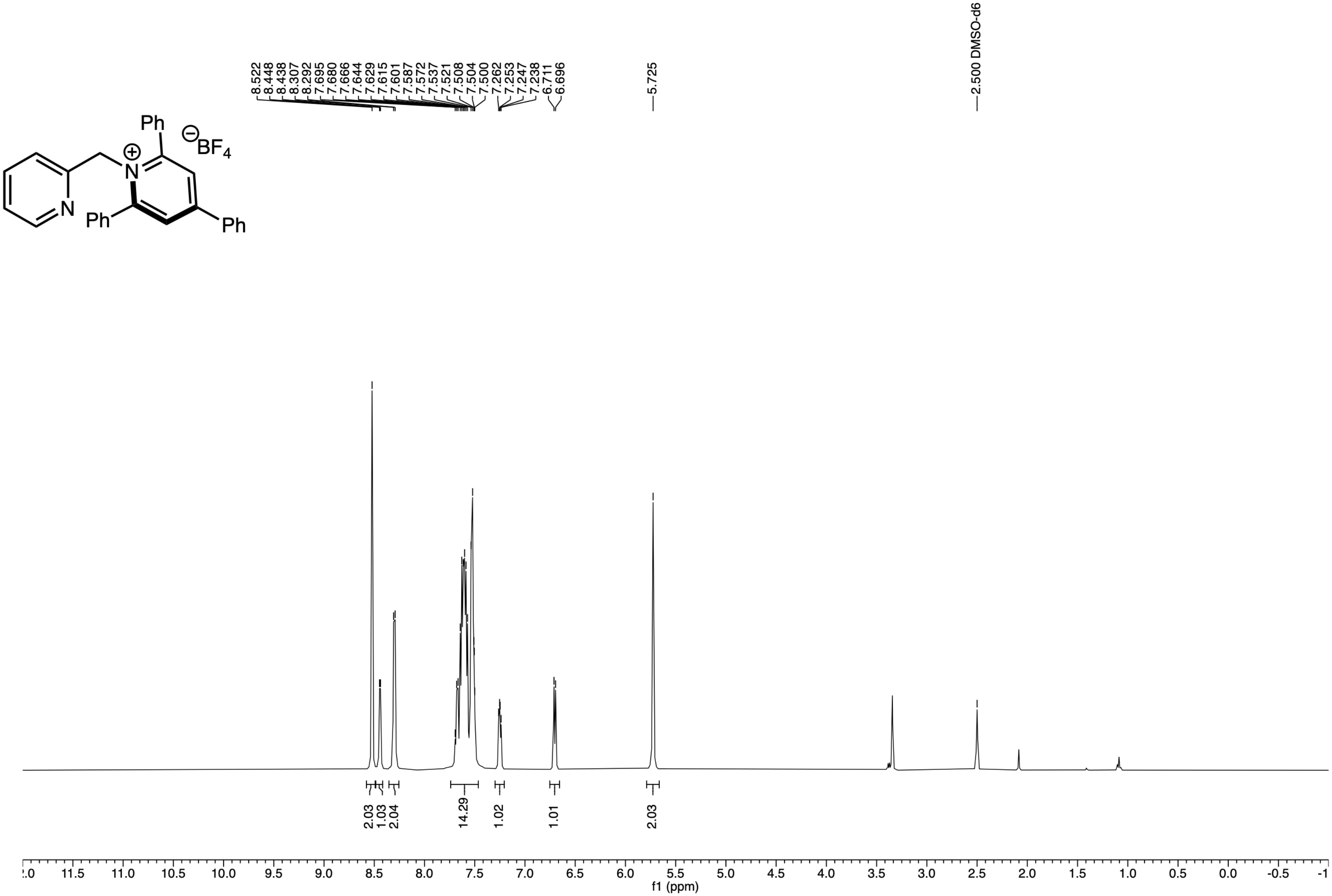

$^{13}C$ NMR (126 MHz, DMSO-$d_6$) spectrum of 2,4,6-triphenyl-1-(pyridin-2-ylmethyl)pyridin-1-ium tetrafluoroborate (**1l**)

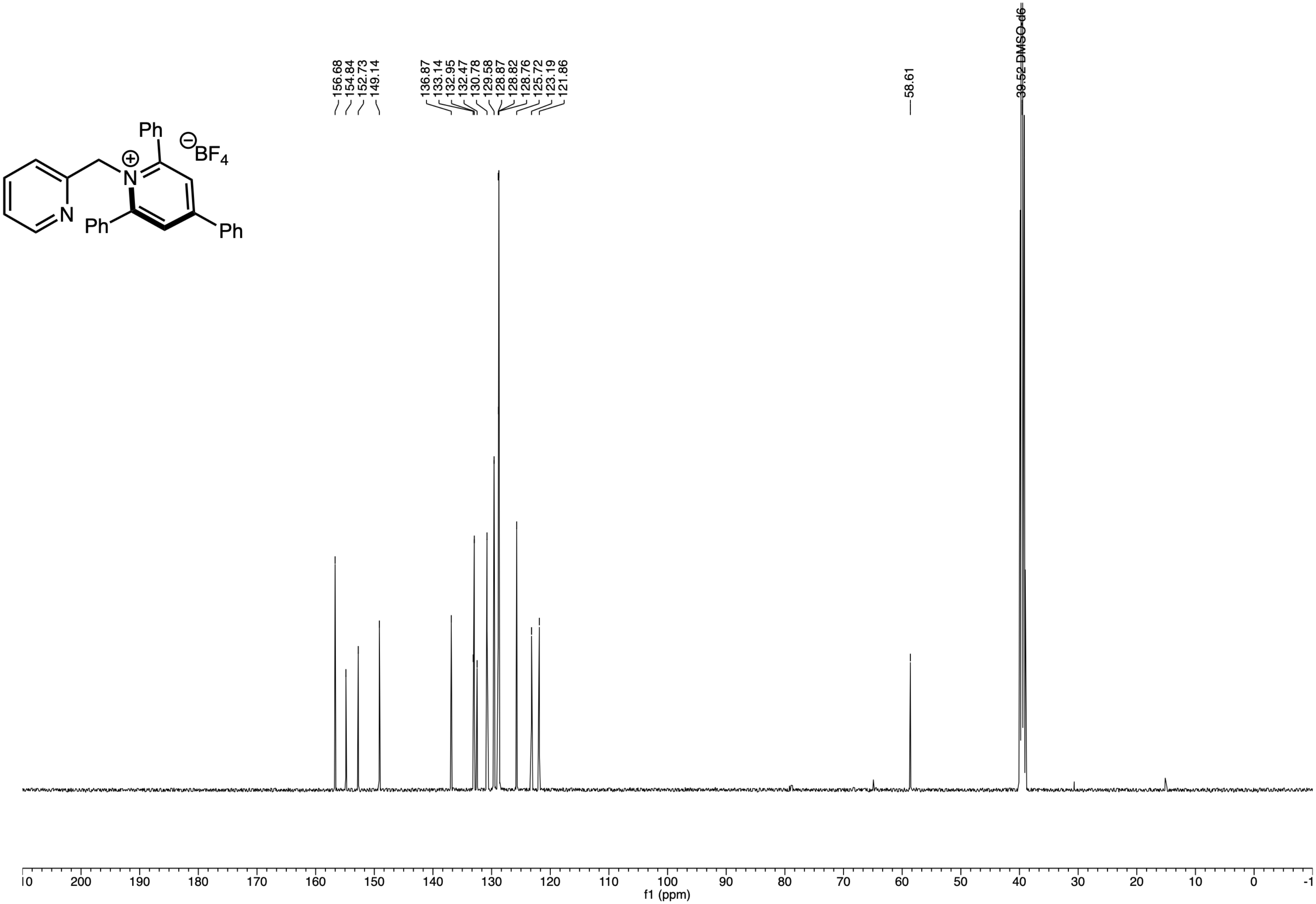

$^{19}F$ NMR (376 MHz, DMSO-$d_6$) spectrum of 2,4,6-triphenyl-1-(pyridin-2-ylmethyl)pyridin-1-ium tetrafluoroborate (**1l**)

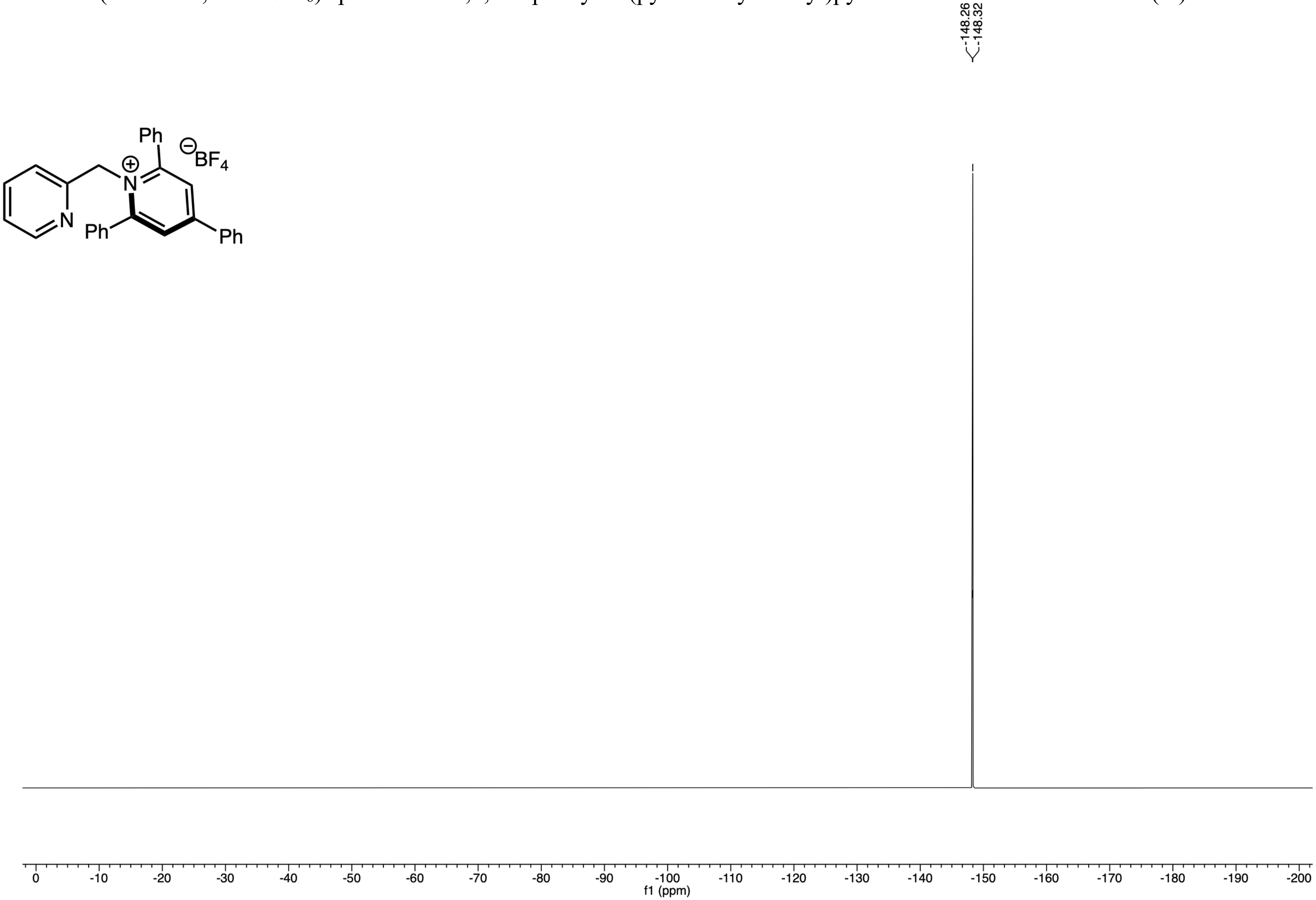

$^{11}B$ NMR (160 MHz, DMSO-$d_6$) spectrum of 2,4,6-triphenyl-1-(pyridin-2-ylmethyl)pyridin-1-ium tetrafluoroborate (**1l**)

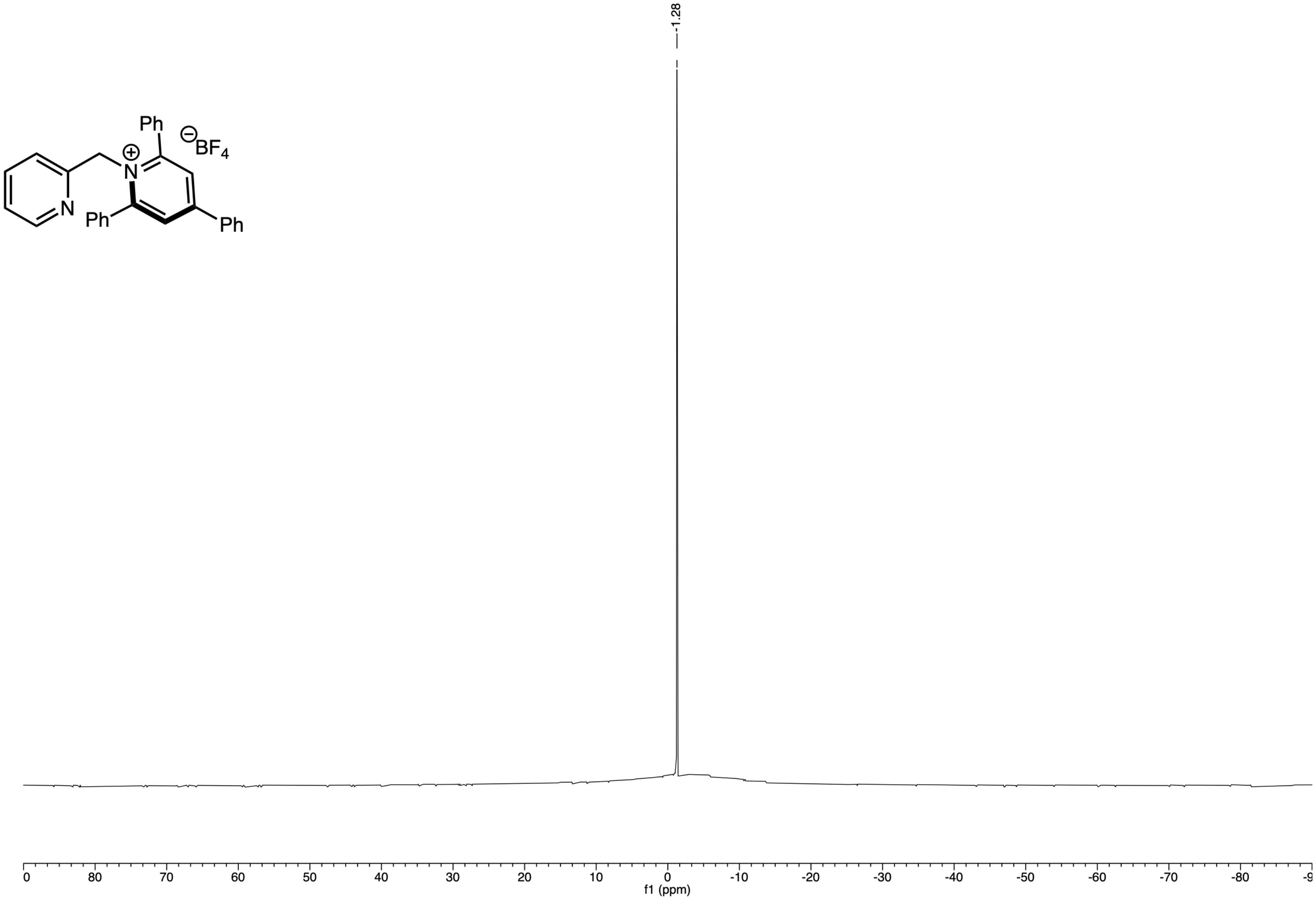

$^1H$ NMR (500 MHz, DMSO-$d_6$) spectrum of 2,4,6-triphenyl-1-(pyrimidin-5-ylmethyl)pyridin-1-ium tetrafluoroborate (**1m**)

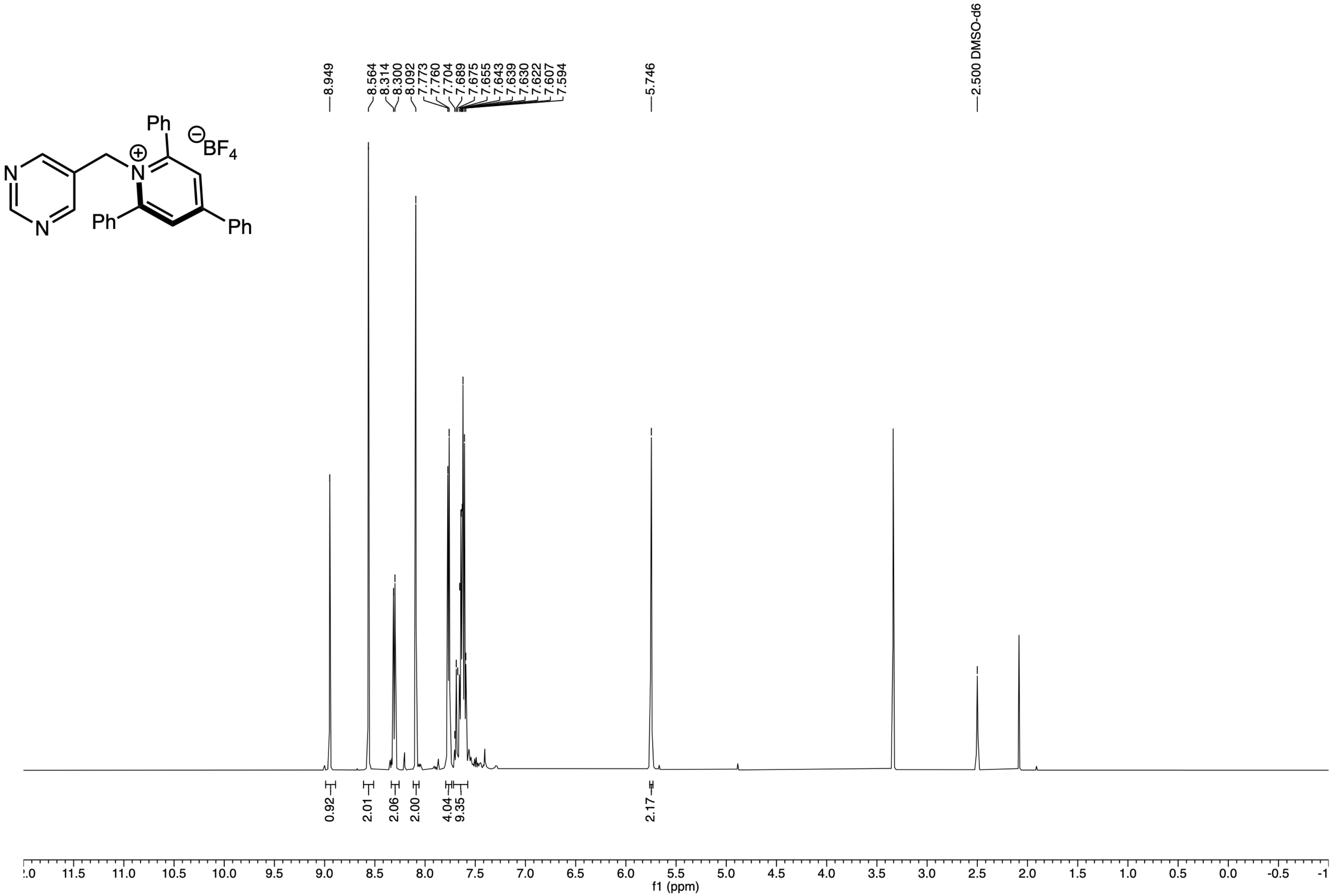

$^{13}C$ NMR (126 MHz, DMSO-$d_6$) spectrum of 2,4,6-triphenyl-1-(pyrimidin-5-ylmethyl)pyridin-1-ium tetrafluoroborate (**1m**)

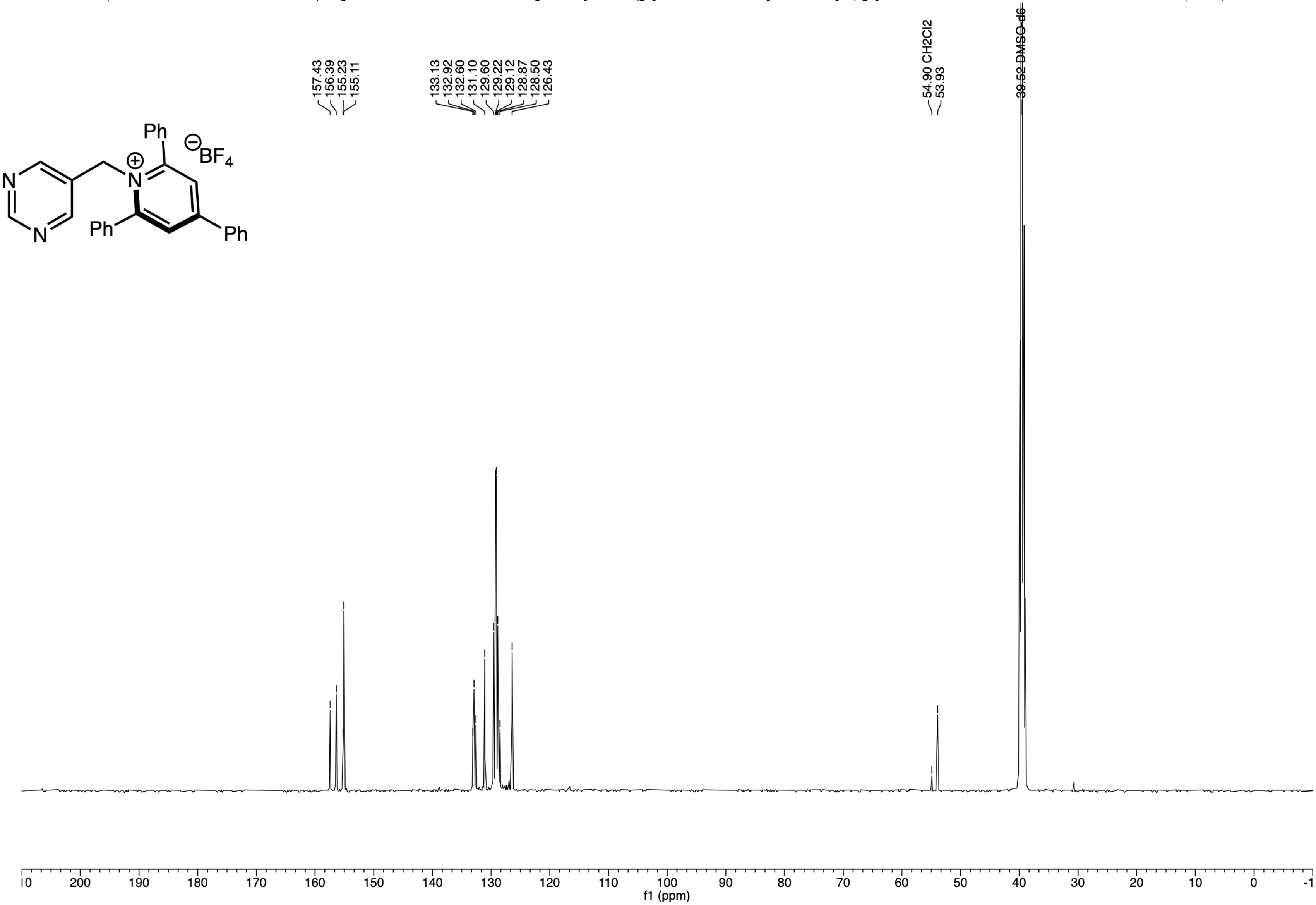

$^{19}F$ NMR (376 MHz, DMSO-$d_6$) spectrum of 2,4,6-triphenyl-1-(pyrimidin-5-ylmethyl)pyridin-1-ium tetrafluoroborate (**1m**)

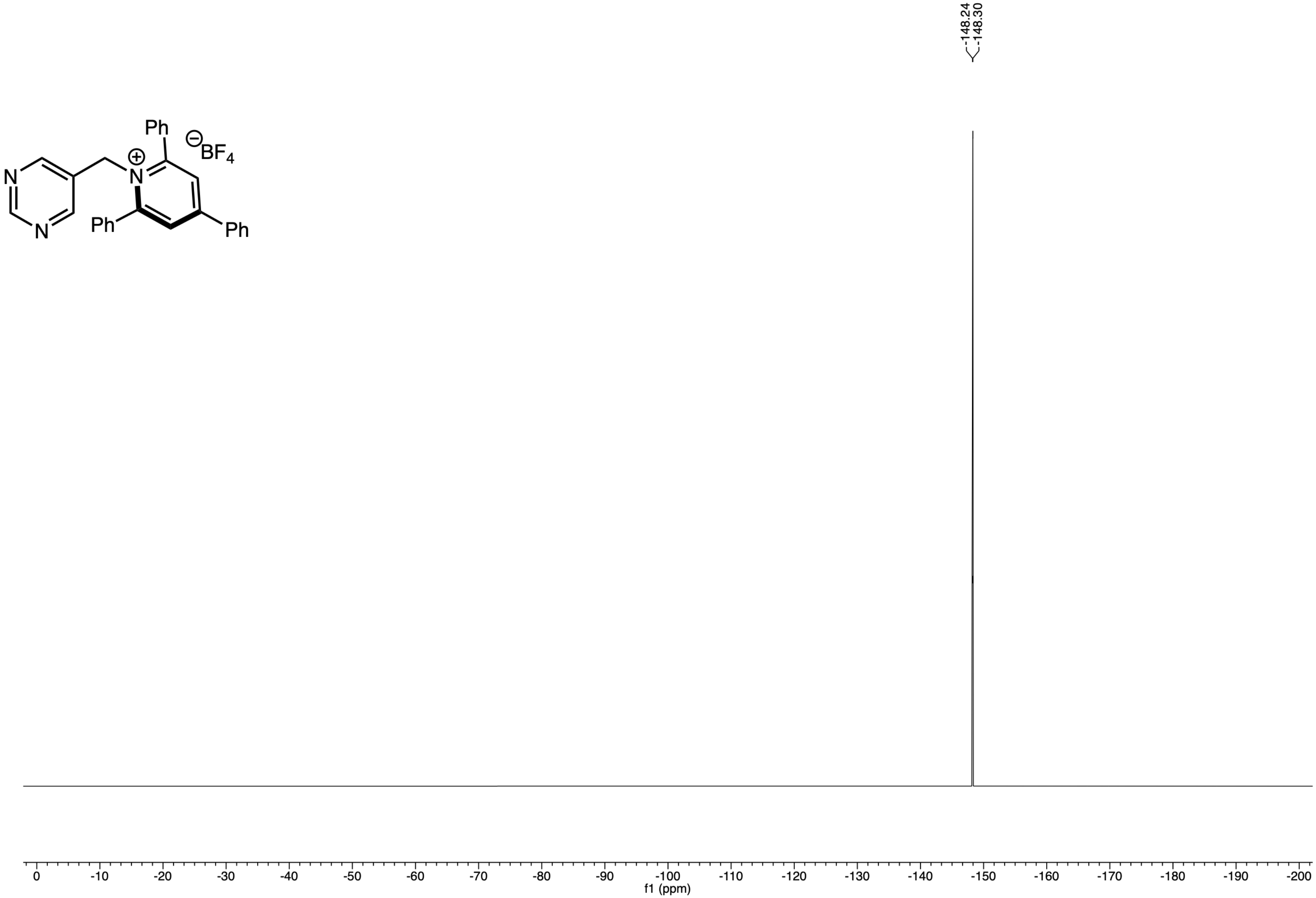

$^{11}B$ NMR (160 MHz, DMSO-$d_6$) spectrum of 2,4,6-triphenyl-1-(pyrimidin-5-ylmethyl)pyridin-1-ium tetrafluoroborate (**1m**)

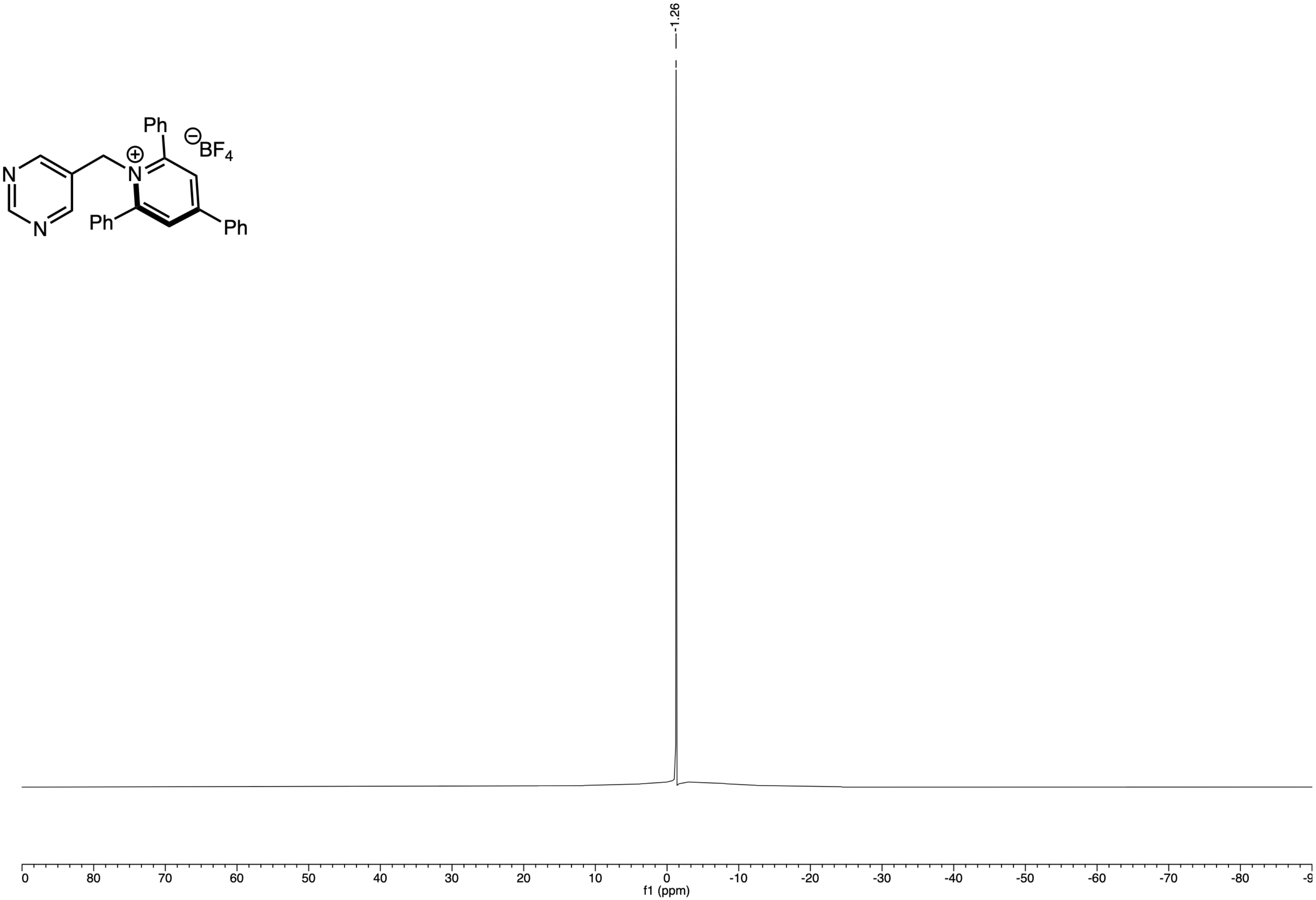

$^1H$ NMR (500 MHz, DMSO-$d_6$) spectrum of 2,4,6-triphenyl-1-(pyrazin-2-ylmethyl)pyridin-1-ium tetrafluoroborate (**1n**)

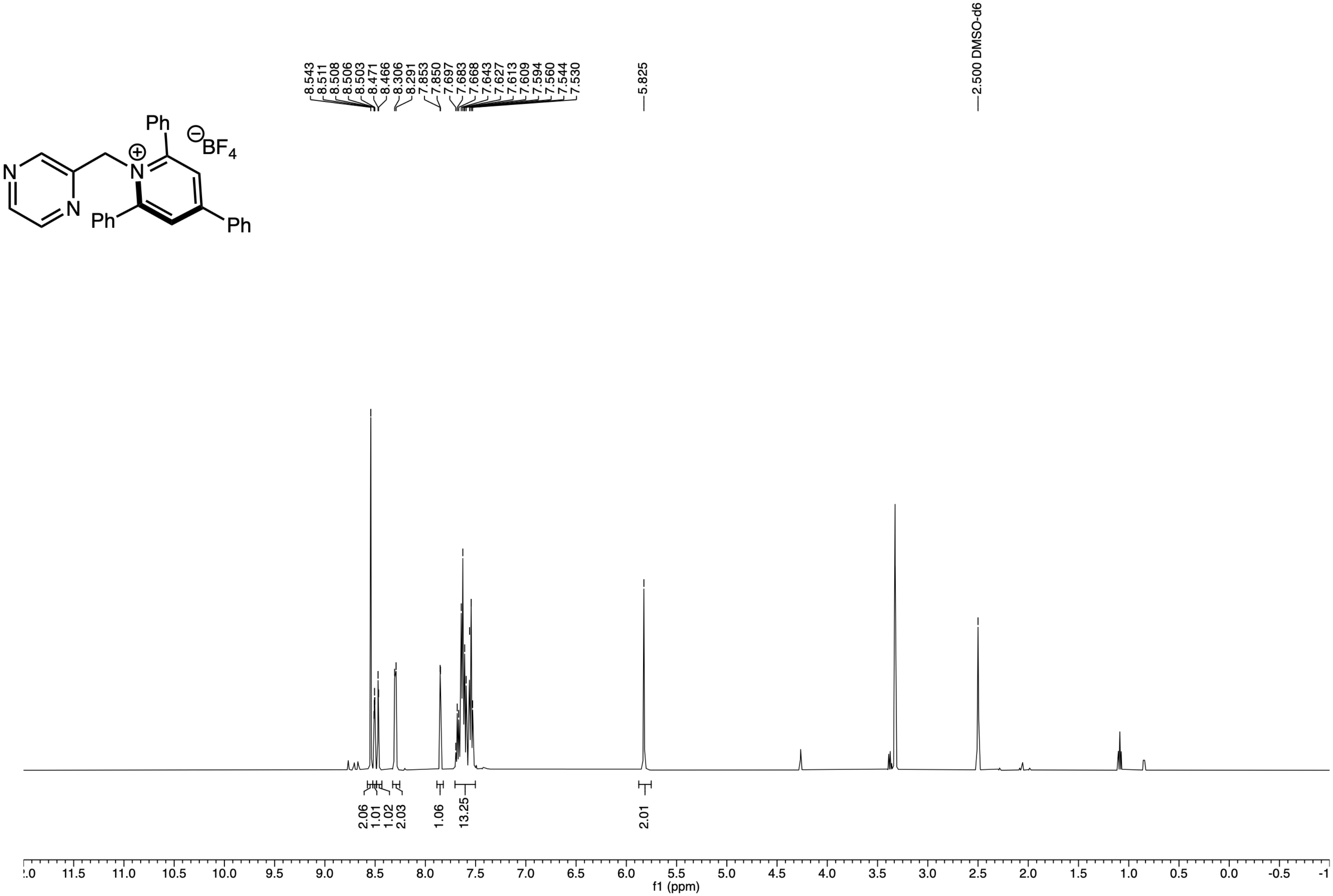

$^{13}C$ NMR (126 MHz, DMSO-$d_6$) spectrum of 2,4,6-triphenyl-1-(pyrazin-2-ylmethyl)pyridin-1-ium tetrafluoroborate (**1n**)

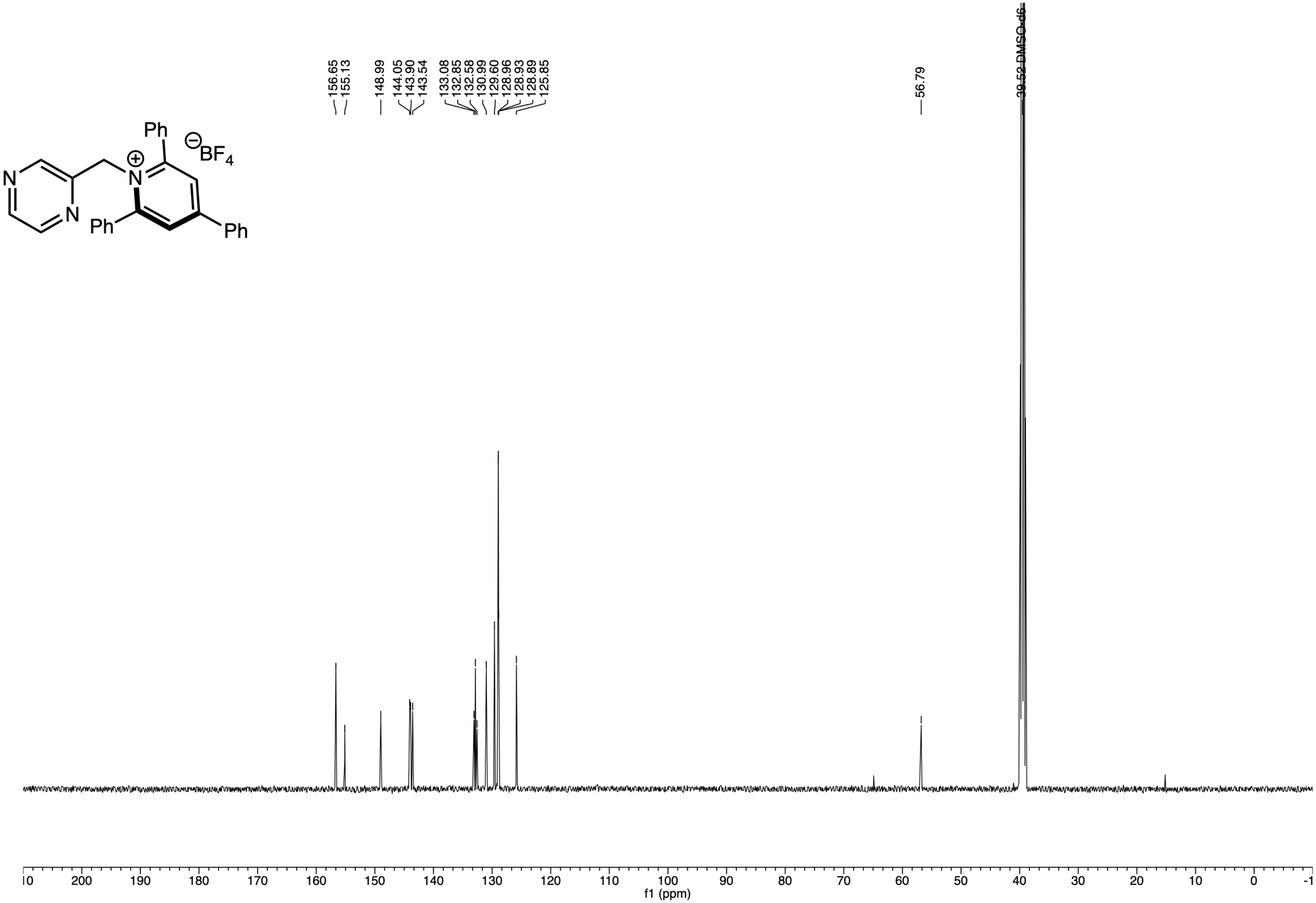

$^{19}F$ NMR (376 MHz, DMSO-$d_6$) spectrum of 2,4,6-triphenyl-1-(pyrazin-2-ylmethyl)pyridin-1-ium tetrafluoroborate (**1n**)

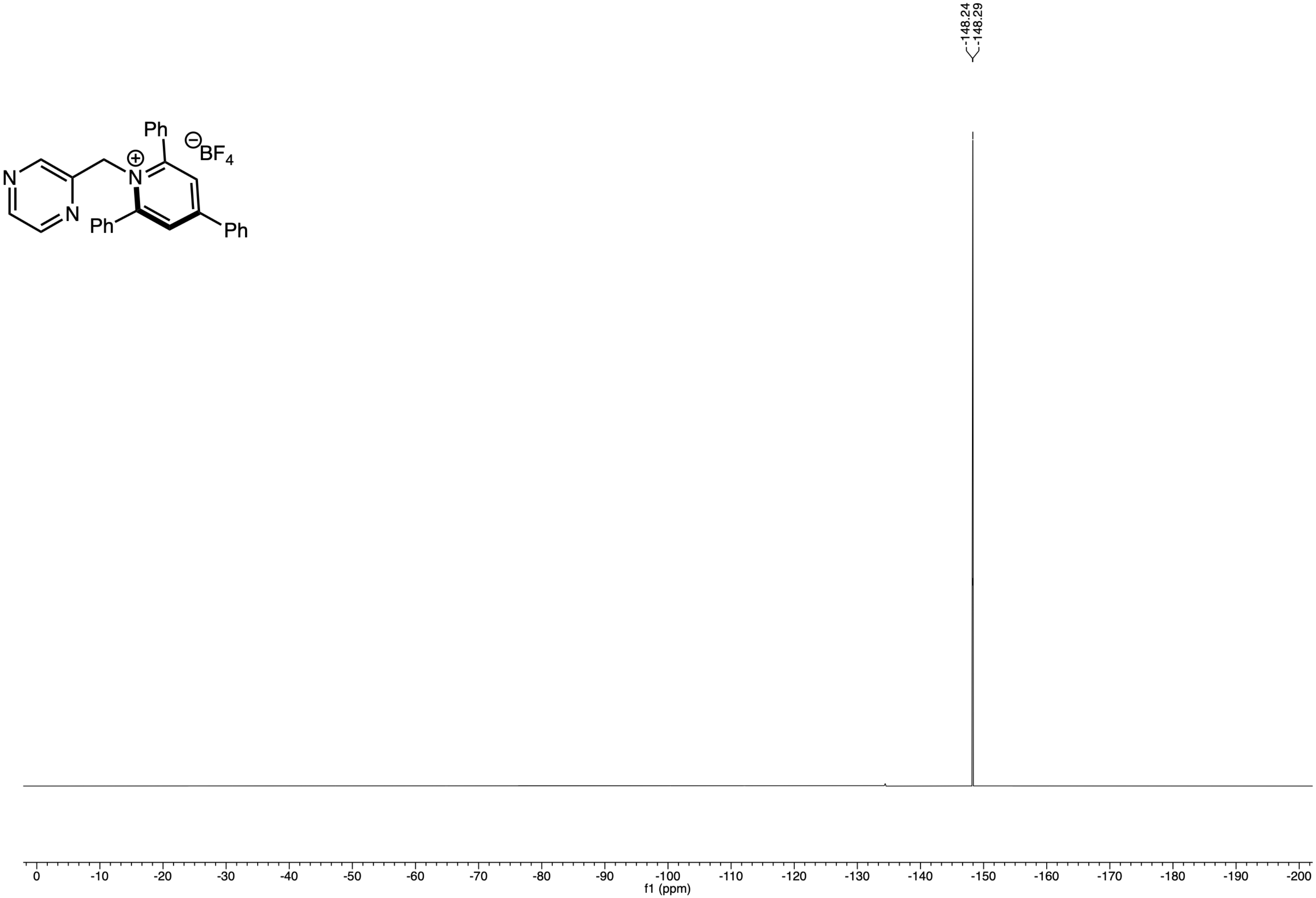

$^{11}B$ NMR (160 MHz, DMSO-$d_6$) spectrum of 2,4,6-triphenyl-1-(pyrazin-2-ylmethyl)pyridin-1-ium tetrafluoroborate (**1n**)

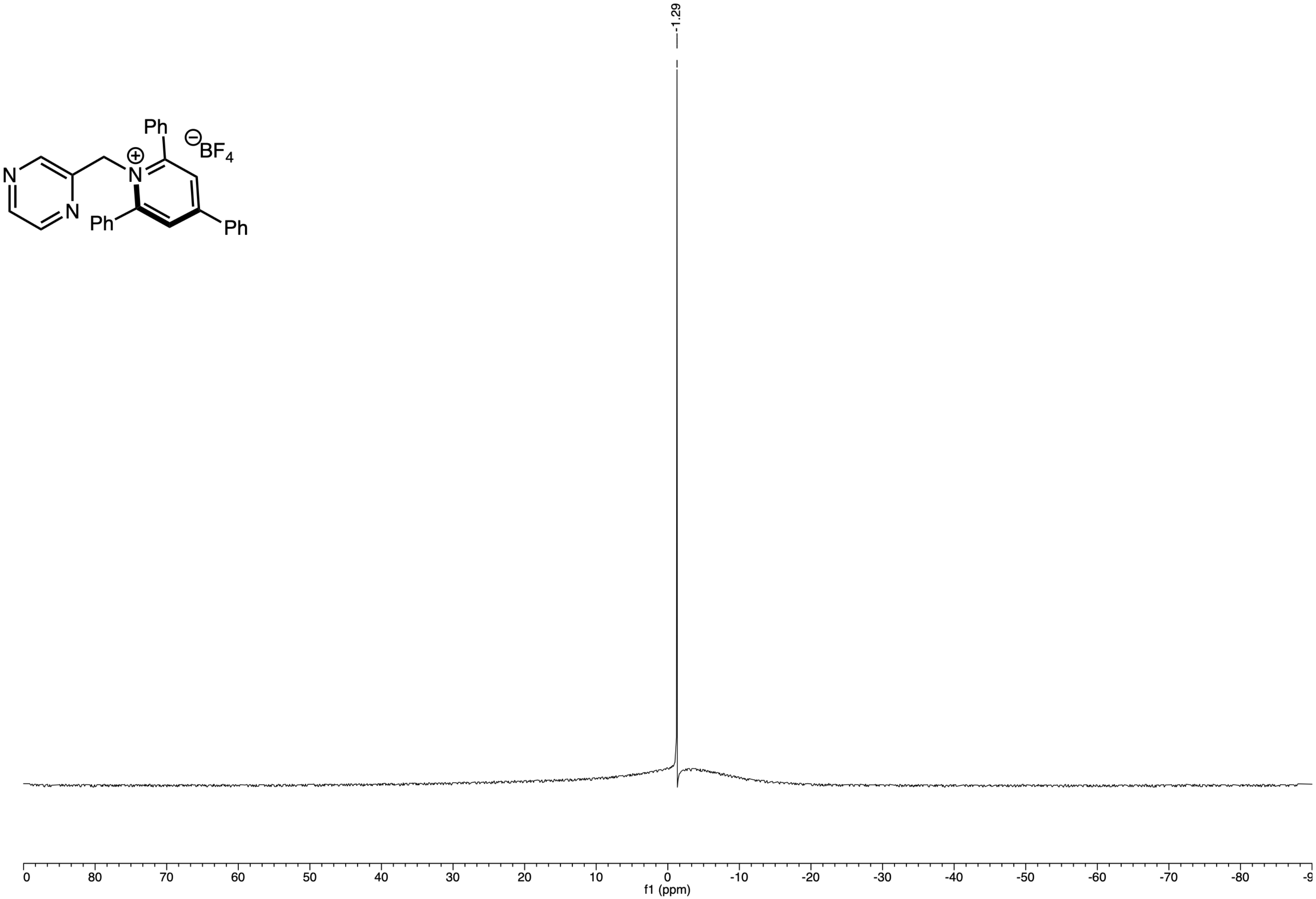

$^1H$ NMR (500 MHz, DMSO-$d_6$) spectrum of 2,4,6-triphenyl-1-(quinolin-6-ylmethyl)pyridin-1-ium tetrafluoroborate (**1o**)

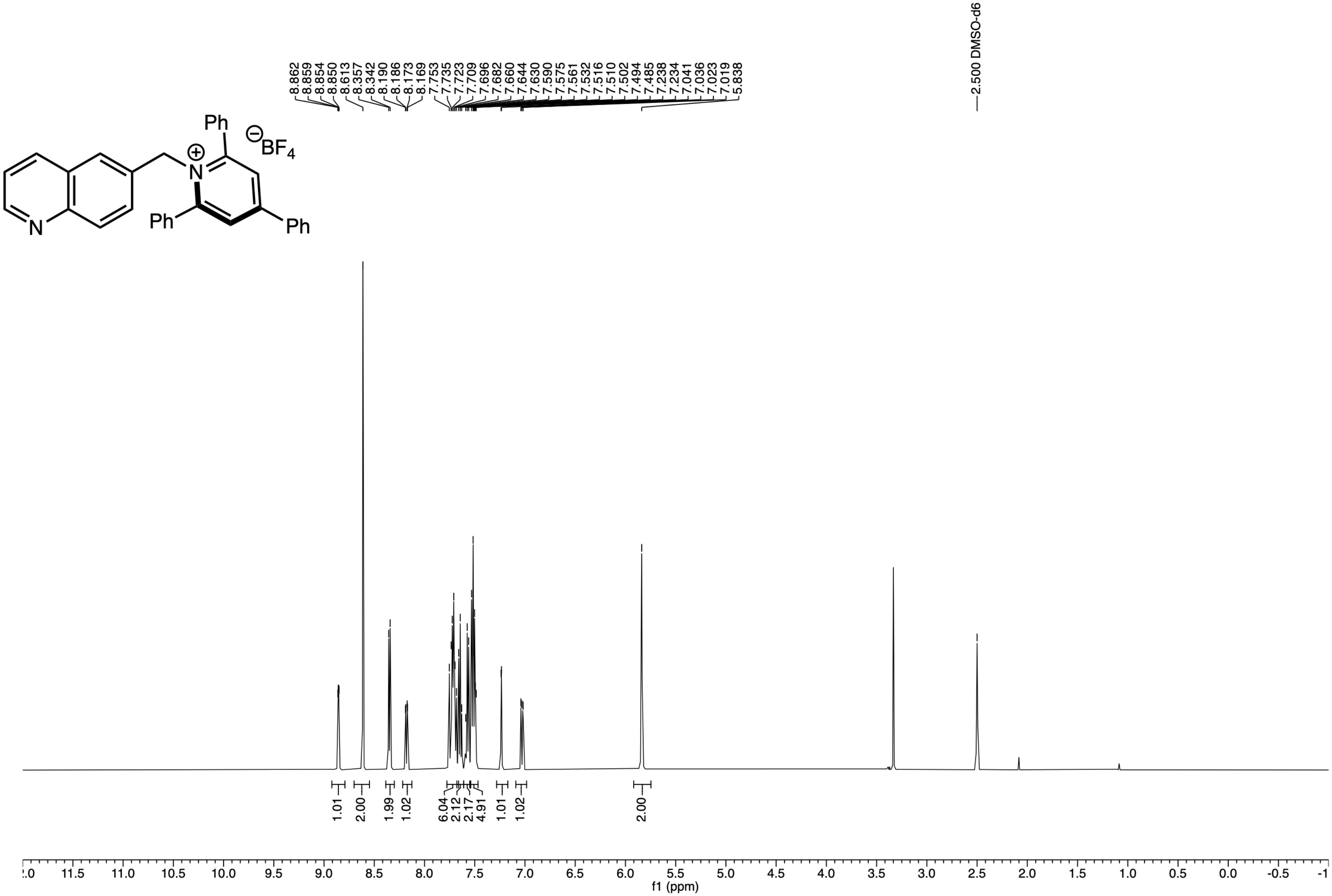

$^{13}C$ NMR (126 MHz, DMSO-$d_6$) spectrum of 2,4,6-triphenyl-1-(quinolin-6-ylmethyl)pyridin-1-ium tetrafluoroborate (**1o**)

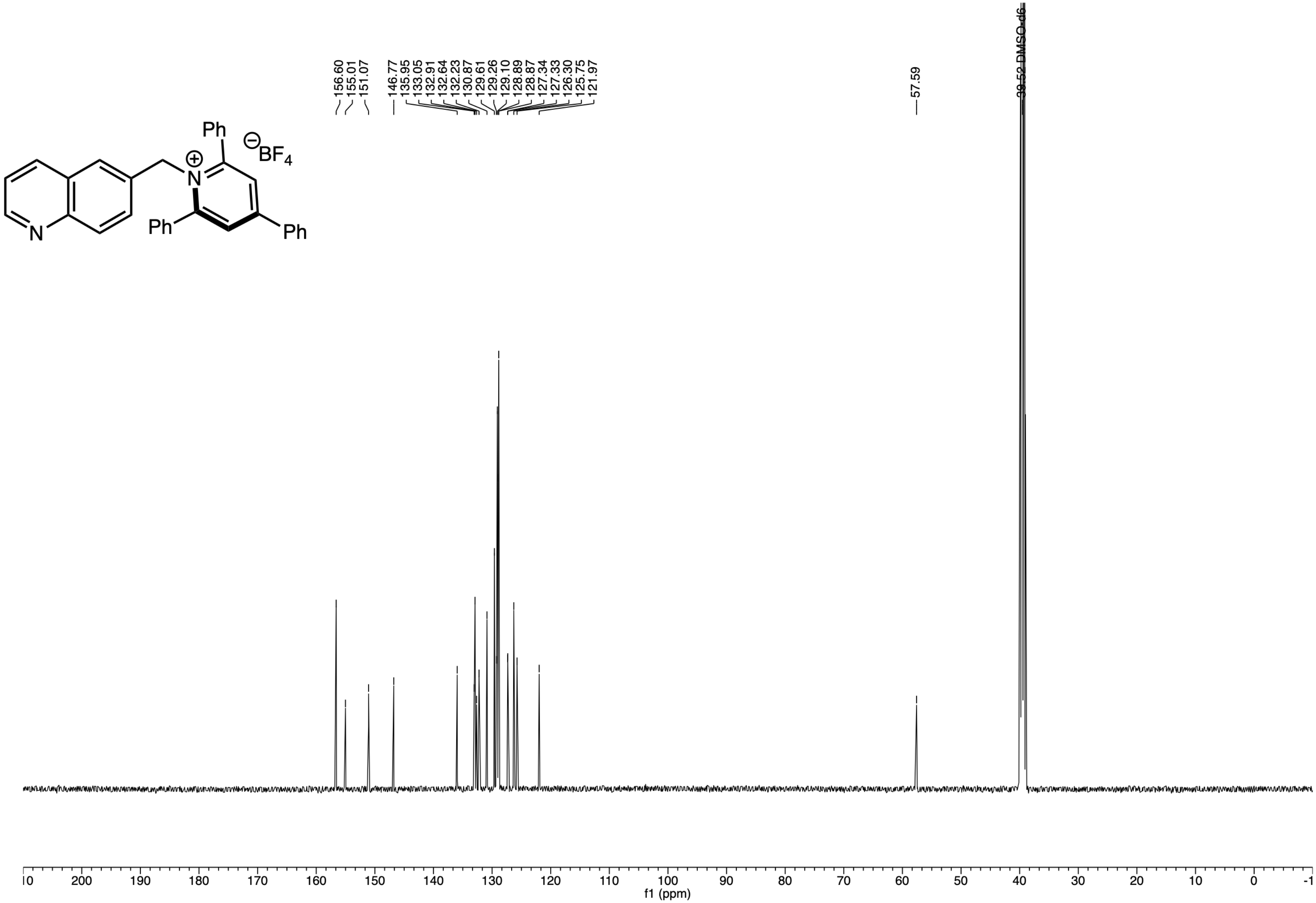

$^{19}F$ NMR (376 MHz, DMSO-$d_6$) spectrum of 2,4,6-triphenyl-1-(quinolin-6-ylmethyl)pyridin-1-ium tetrafluoroborate (**1o**)

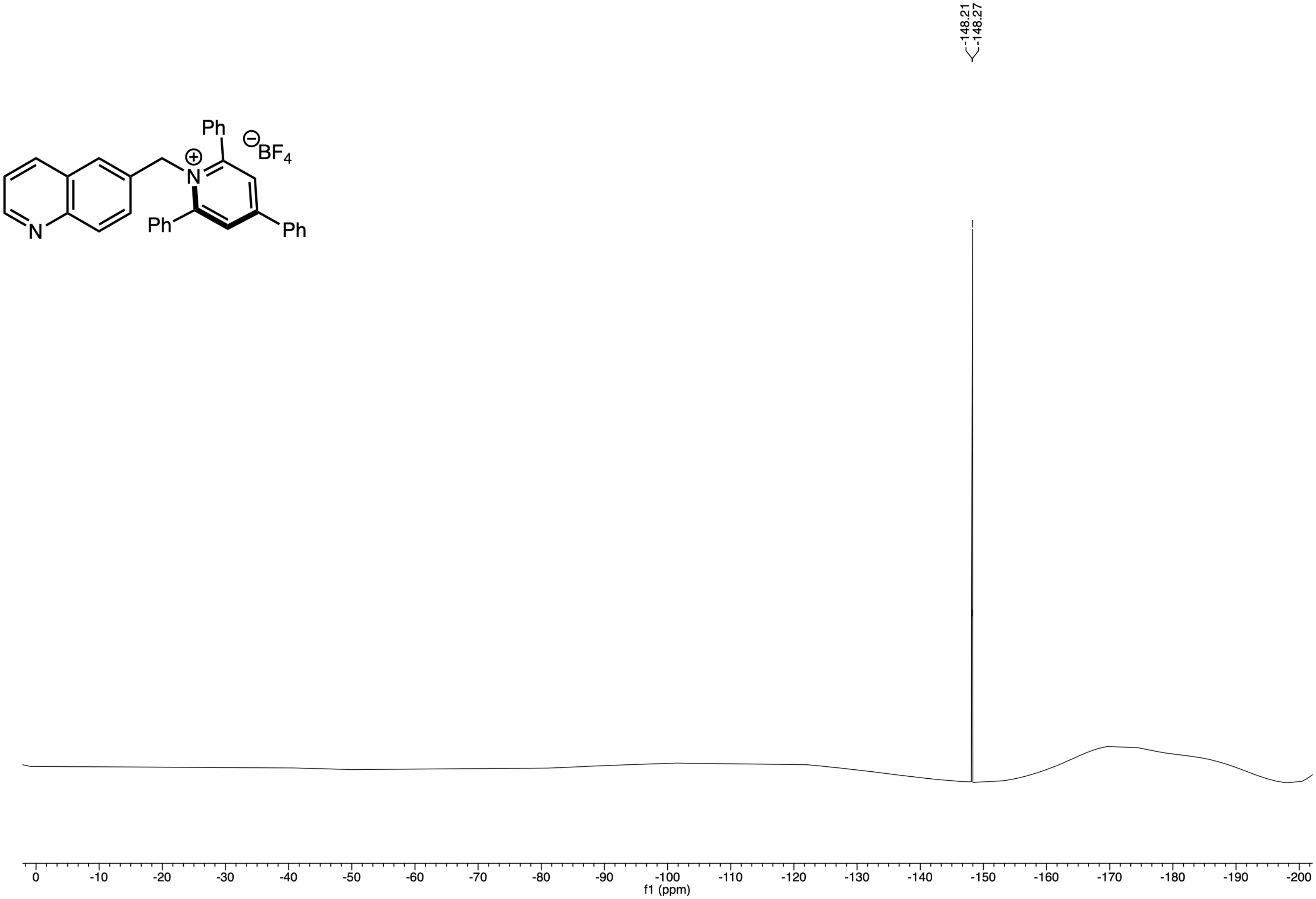

$^{11}B$ NMR (160 MHz, DMSO-$d_6$) spectrum of 2,4,6-triphenyl-1-(quinolin-6-ylmethyl)pyridin-1-ium tetrafluoroborate (**1o**)

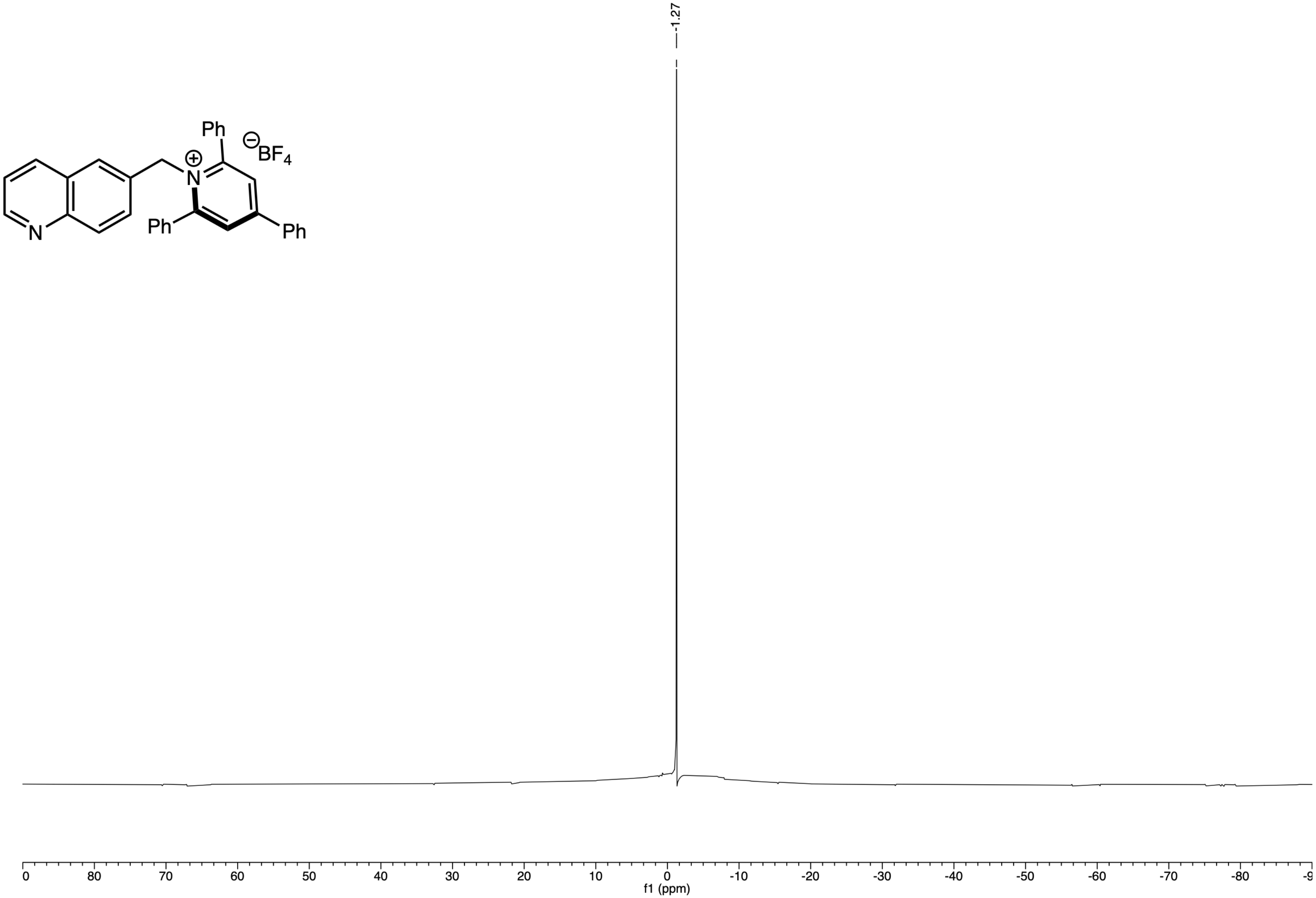

$^1H$ NMR (500 MHz, DMSO-$d_6$) spectrum of 1-((5,6-dimethoxypyridin-3-yl)methyl)-2,4,6-triphenylpyridin-1-ium tetrafluoroborate (**1p**)

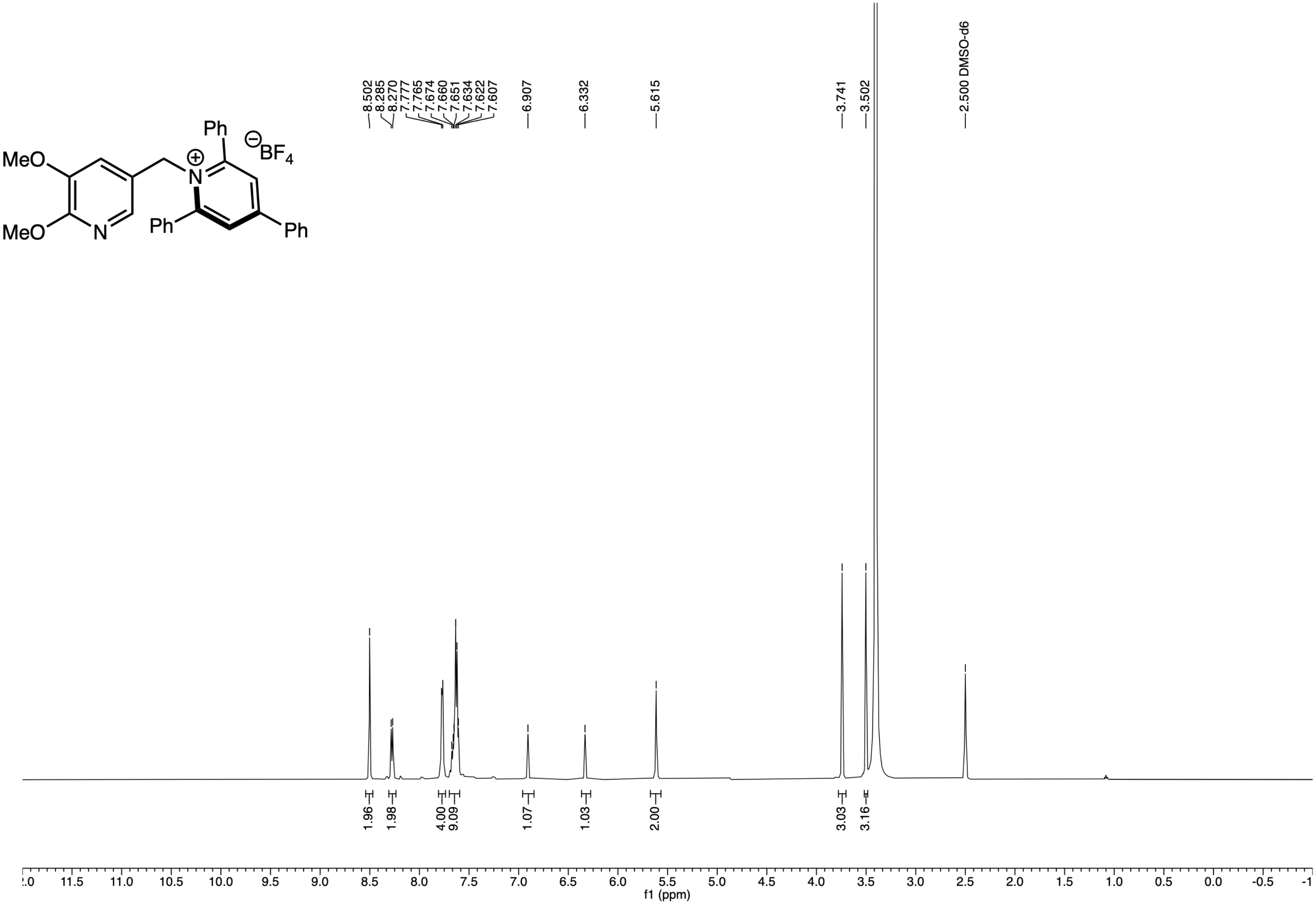

$^{13}C$ NMR (126 MHz, DMSO-$d_6$) spectrum of 1-((5,6-dimethoxypyridin-3-yl)methyl)-2,4,6-triphenylpyridin-1-ium tetrafluoroborate (**1p**)

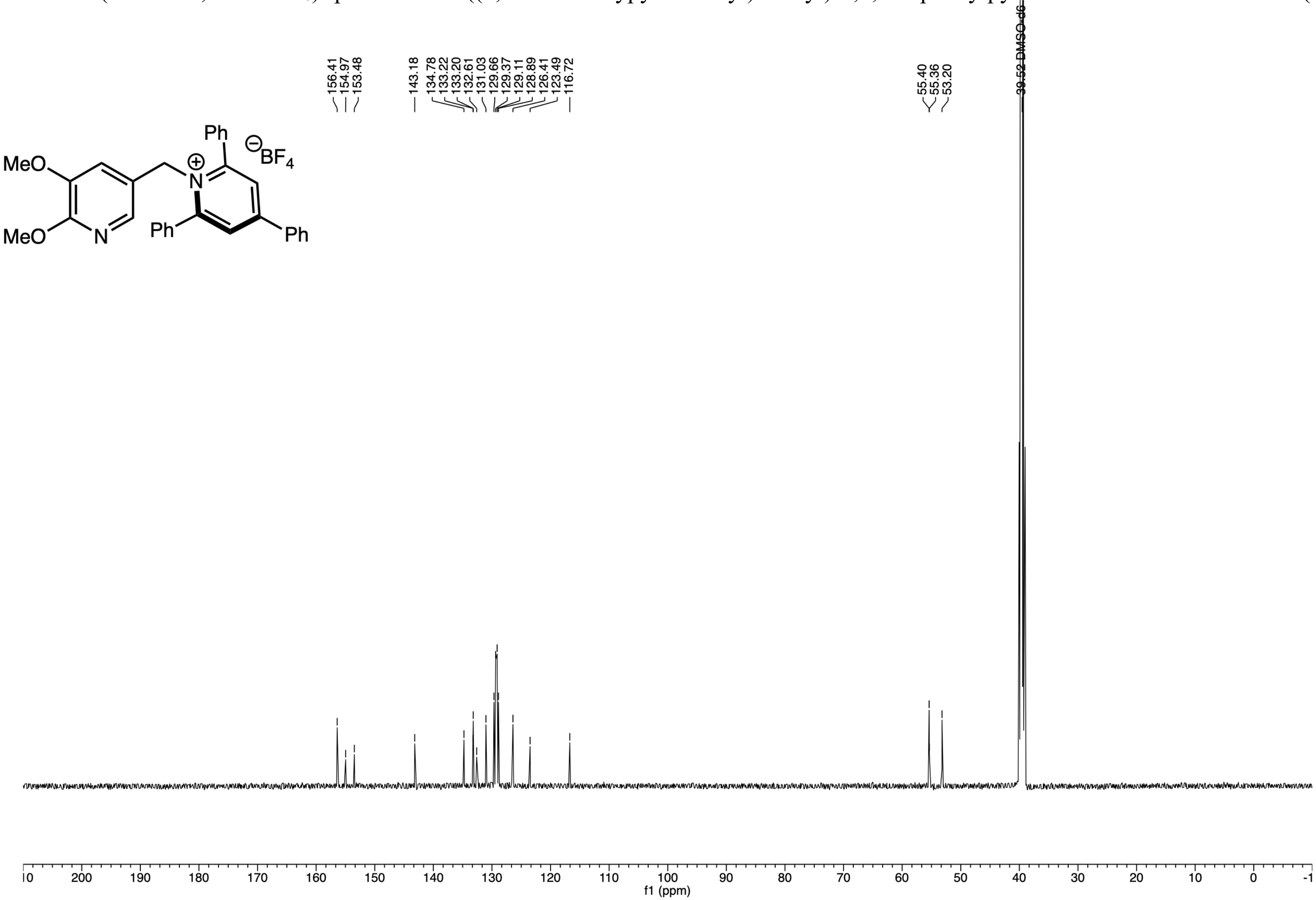

$^{19}F$ NMR (376 MHz, DMSO-$d_6$) spectrum of 1-((5,6-dimethoxypyridin-3-yl)methyl)-2,4,6-triphenylpyridin-1-ium tetrafluoroborate (**1p**)

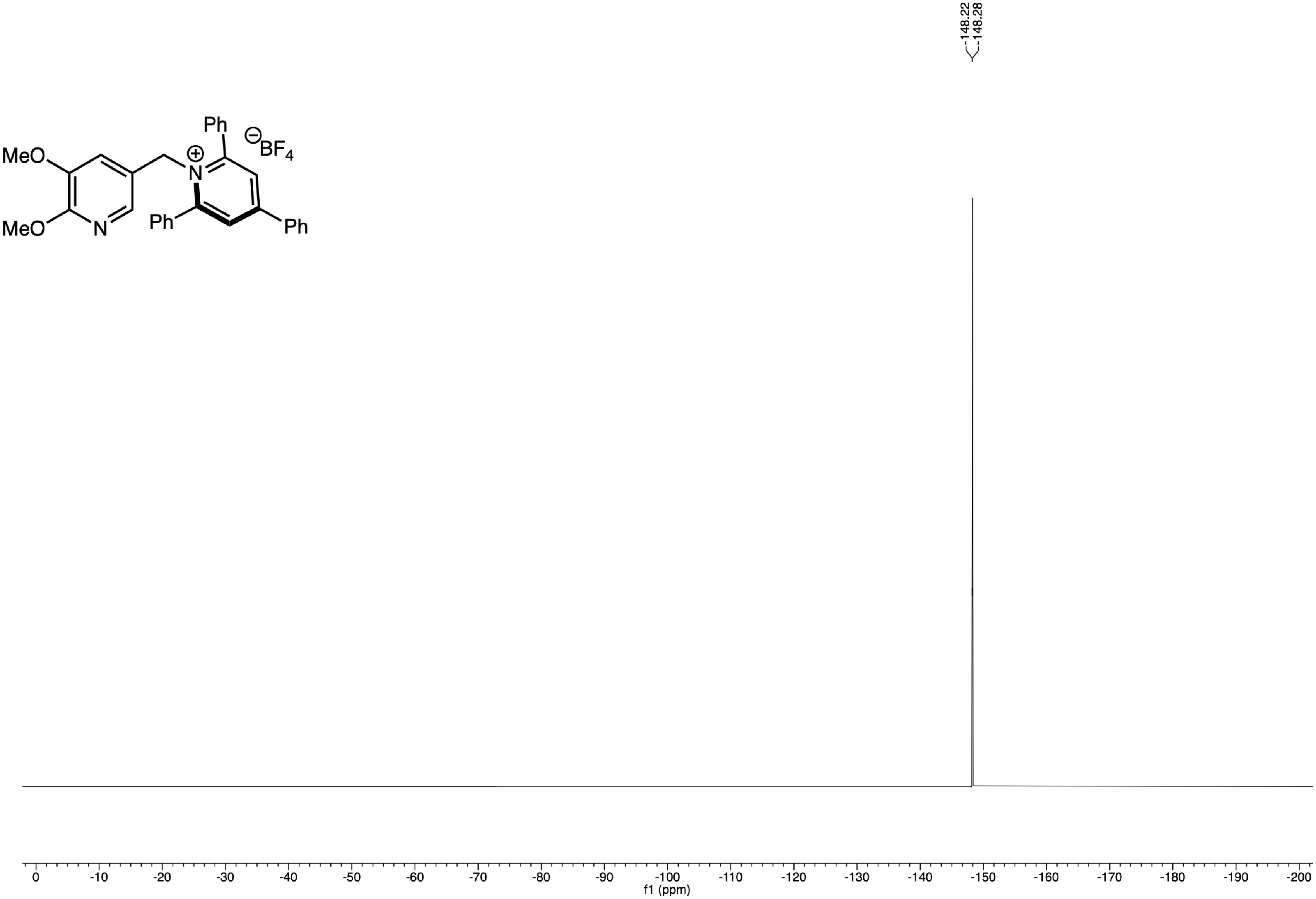

$^{11}B$ NMR (160 MHz, DMSO-$d_6$) spectrum of 1-((5,6-dimethoxypyridin-3-yl)methyl)-2,4,6-triphenylpyridin-1-ium tetrafluoroborate (**1p**)

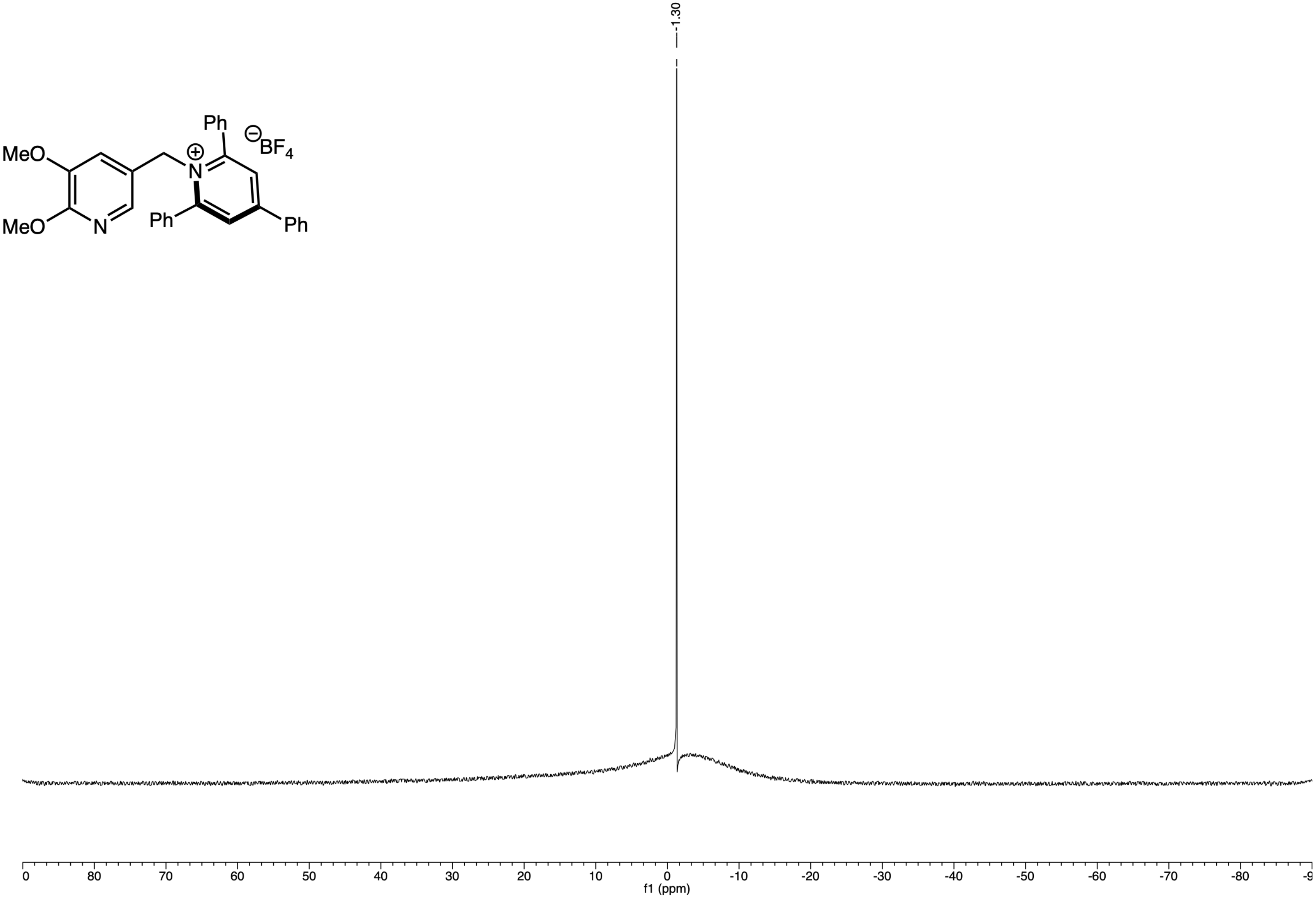

$^{1}H$ NMR (500 MHz, DMSO-$d_6$) spectrum of 1-([2,2'-bipyridin]-5-ylmethyl)-2,4,6-triphenylpyridin-1-ium tetrafluoroborate (**1q**)

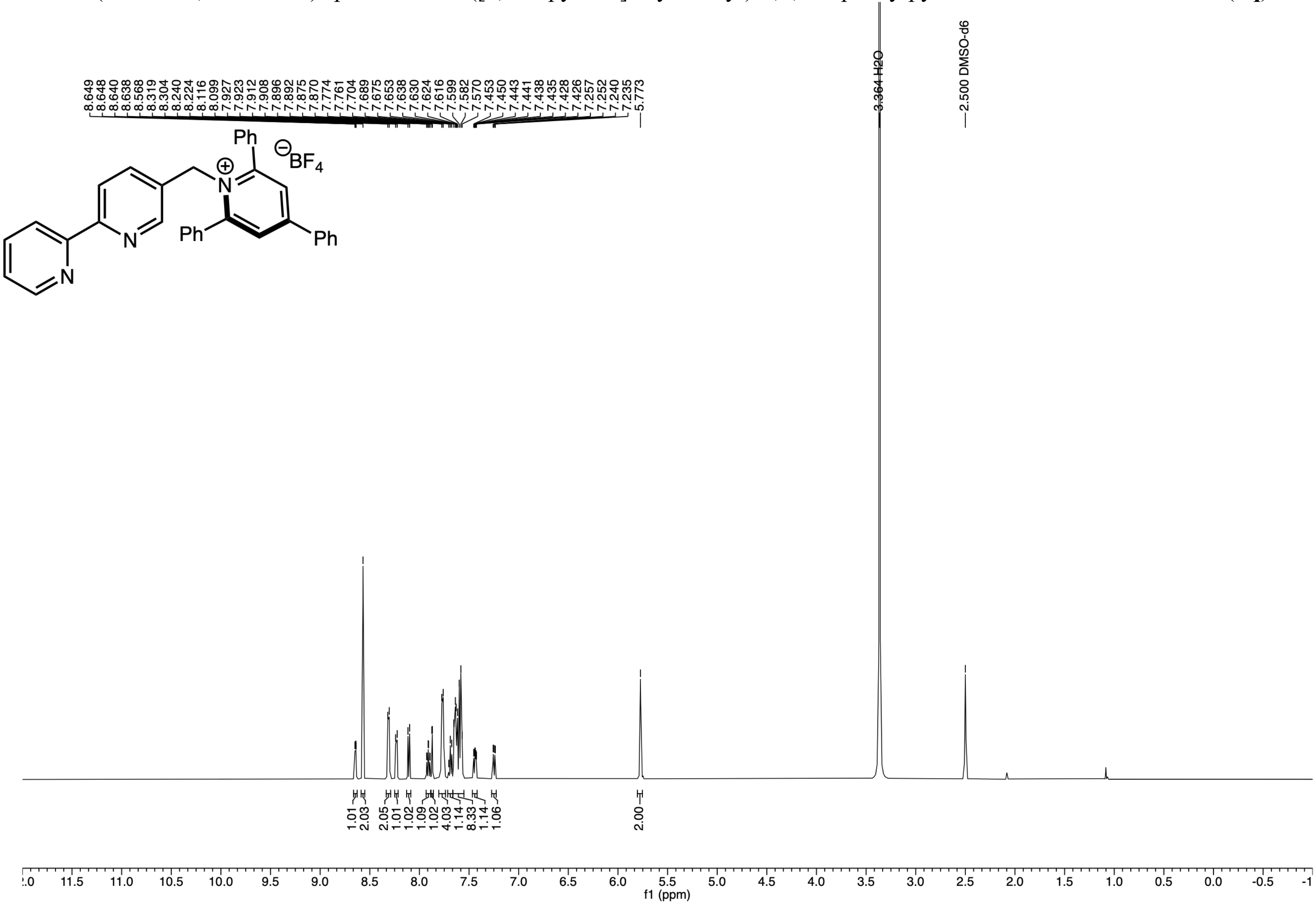

$^{13}C$ NMR (126 MHz, DMSO-$d_6$) spectrum of 1-([2,2'-bipyridin]-5-ylmethyl)-2,4,6-triphenylpyridin-1-ium tetrafluoroborate (**1q**)

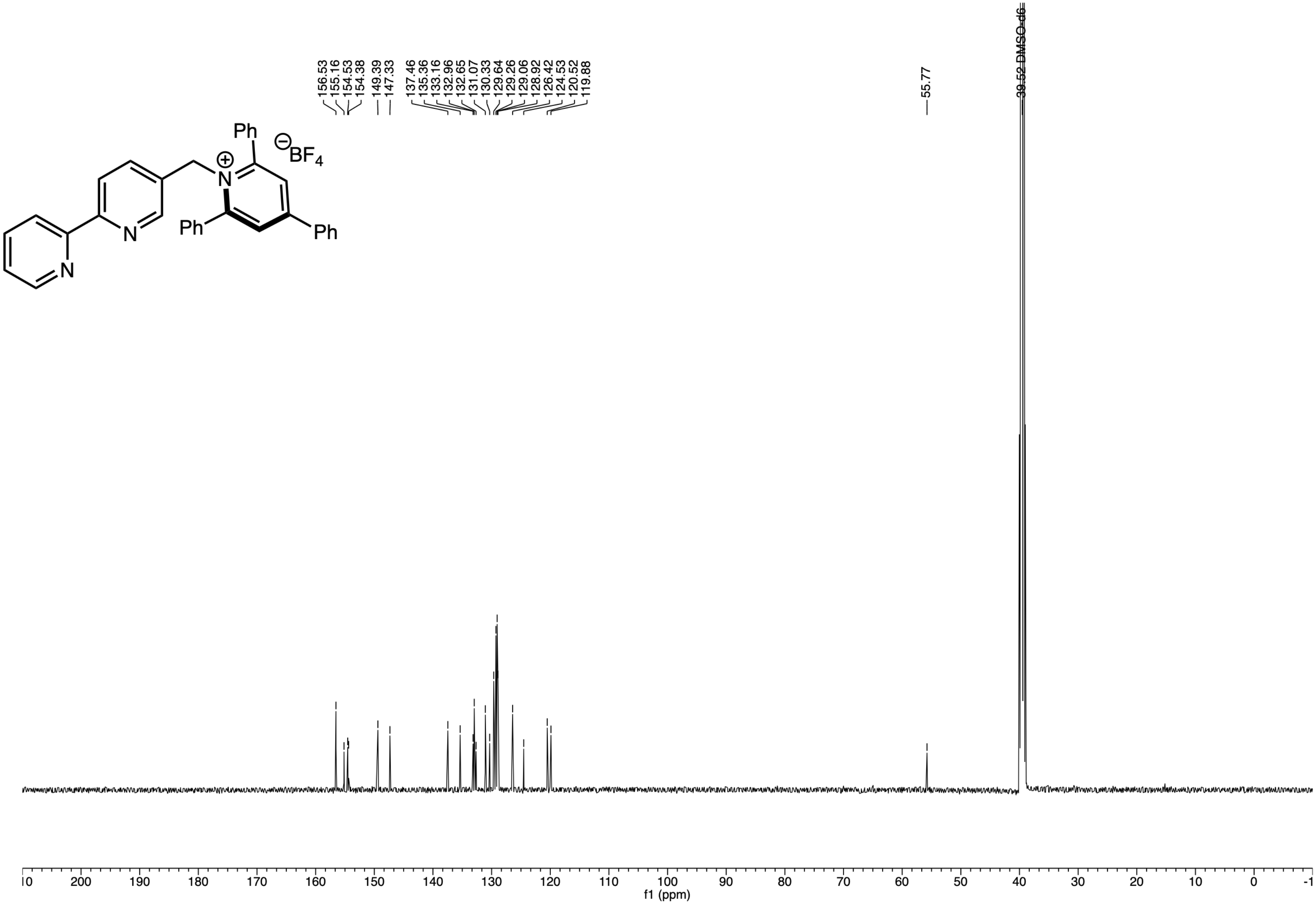

$^{19}F$ NMR (376 MHz, DMSO-$d_6$) spectrum of 1-([2,2'-bipyridin]-5-ylmethyl)-2,4,6-triphenylpyridin-1-ium tetrafluoroborate (**1q**)

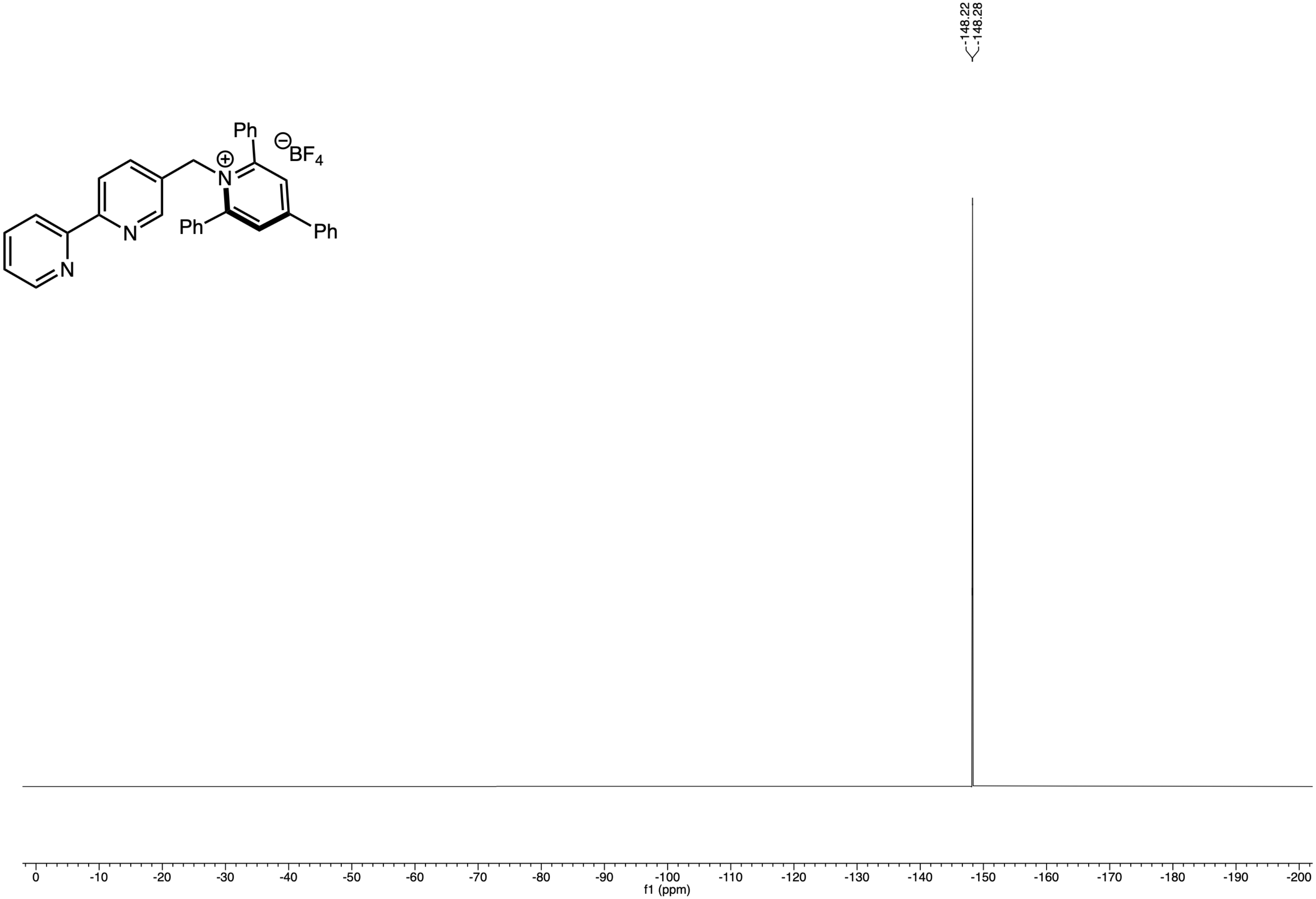

$^{11}B$ NMR (160 MHz, DMSO-$d_6$) spectrum of 1-([2,2'-bipyridin]-5-ylmethyl)-2,4,6-triphenylpyridin-1-ium tetrafluoroborate (**1q**)

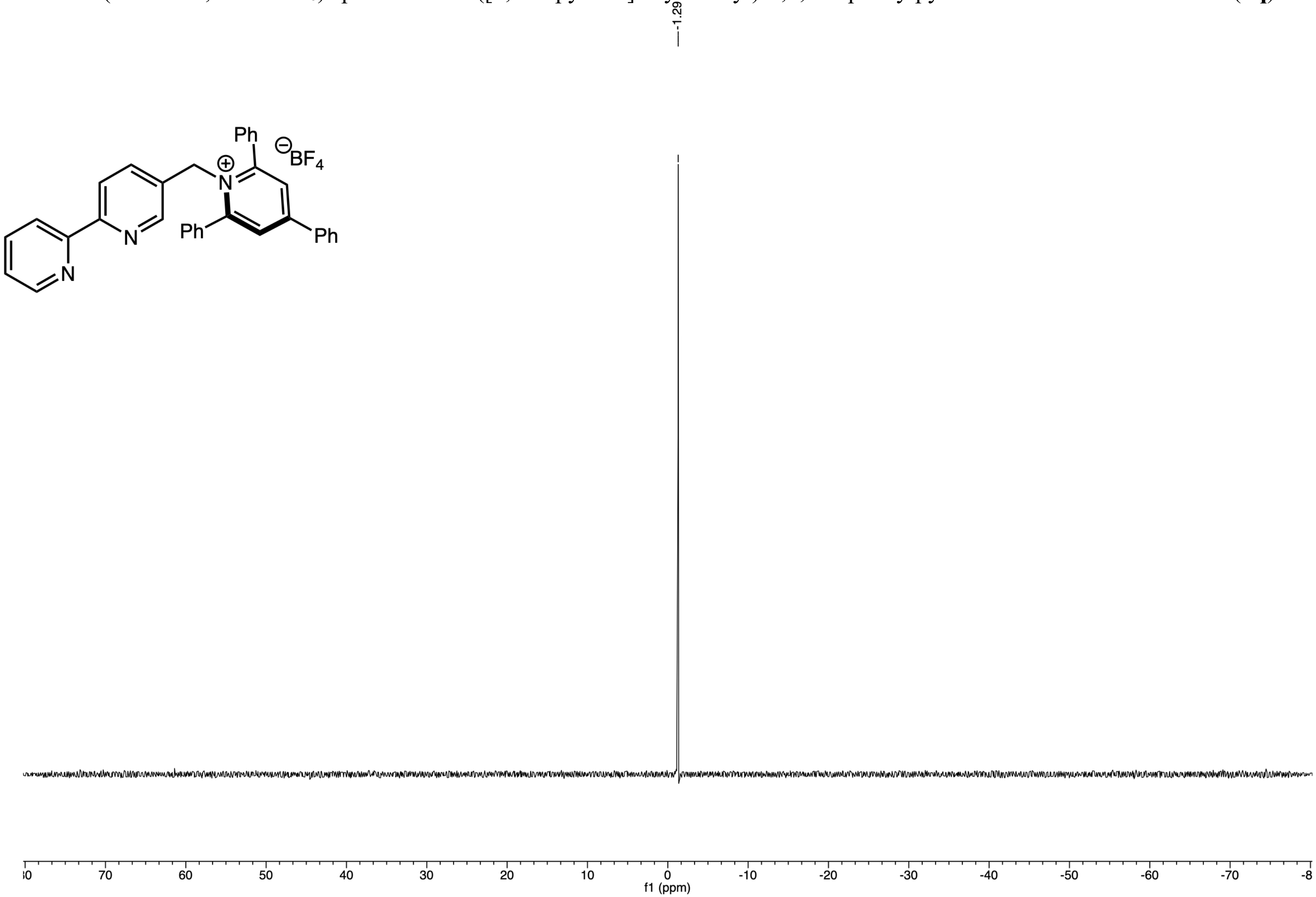

$^1H$ NMR (500 MHz, DMSO-$d_6$) spectrum of 2,4,6-triphenyl-1-(thiazol-2-ylmethyl)pyridin-1-ium tetrafluoroborate (**1r**)

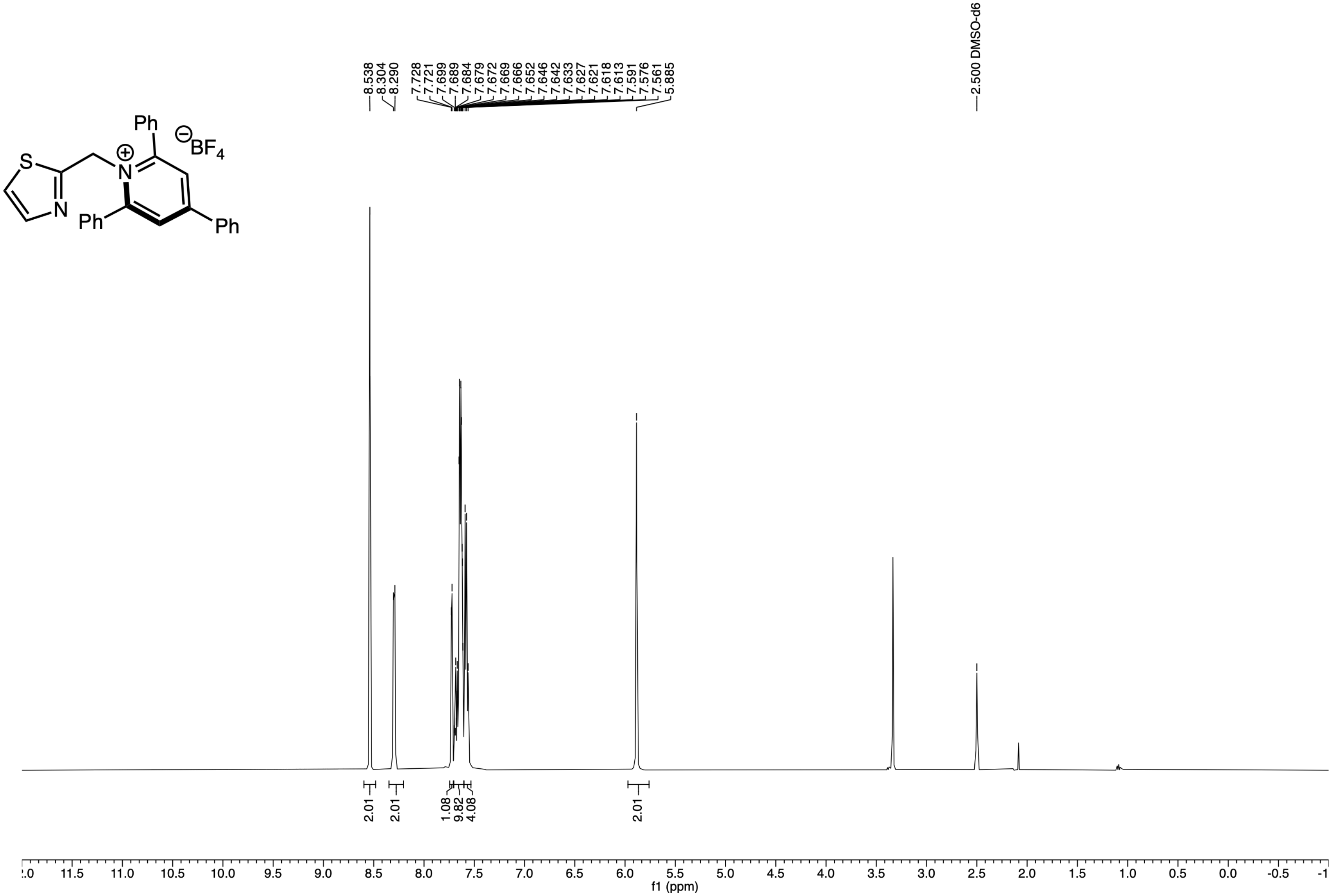

$^{13}C$ NMR (126 MHz, DMSO-$d_6$) spectrum of 2,4,6-triphenyl-1-(thiazol-2-ylmethyl)pyridin-1-ium tetrafluoroborate (**1r**)

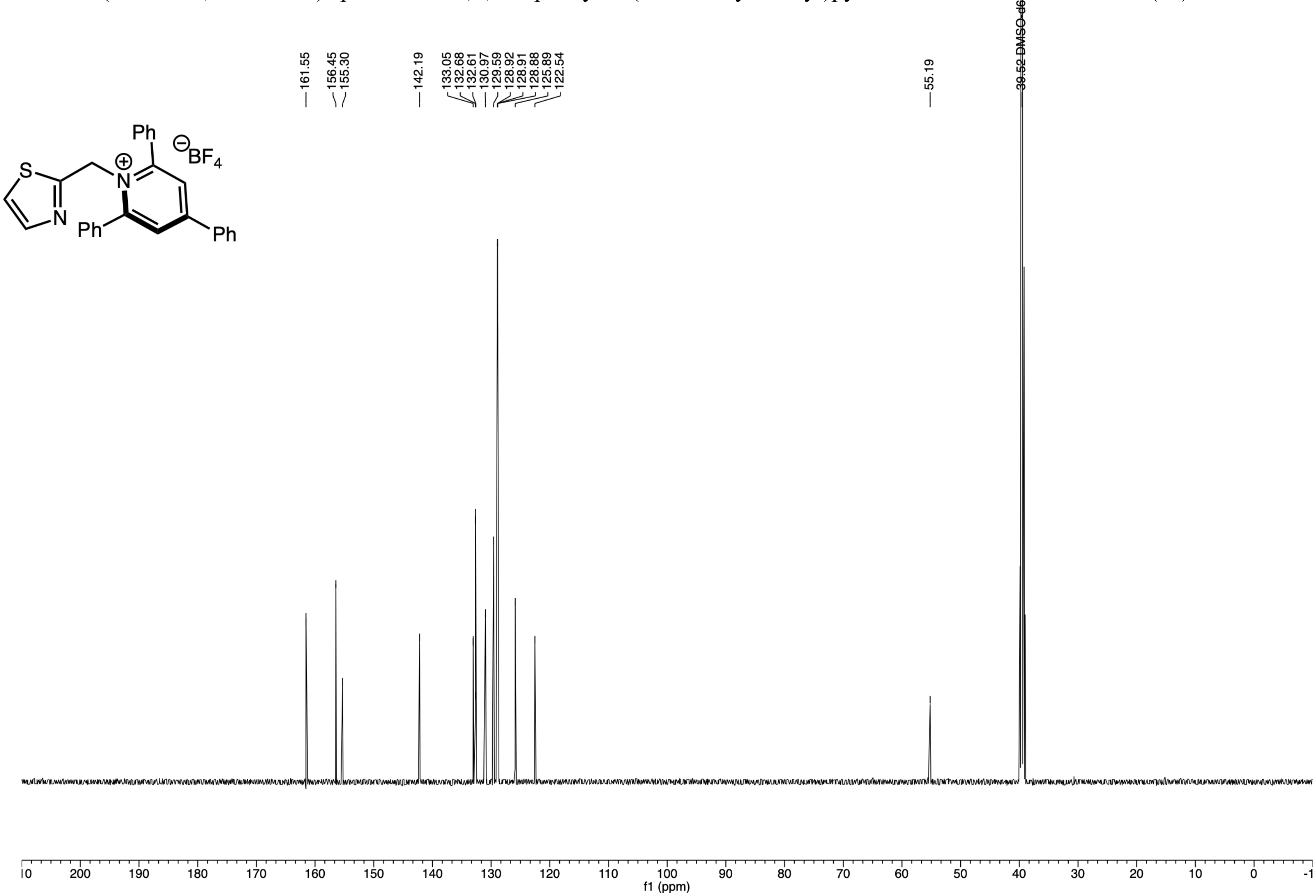

$^{19}F$ NMR (376 MHz, DMSO-$d_6$) spectrum of 2,4,6-triphenyl-1-(thiazol-2-ylmethyl)pyridin-1-ium tetrafluoroborate (**1r**)

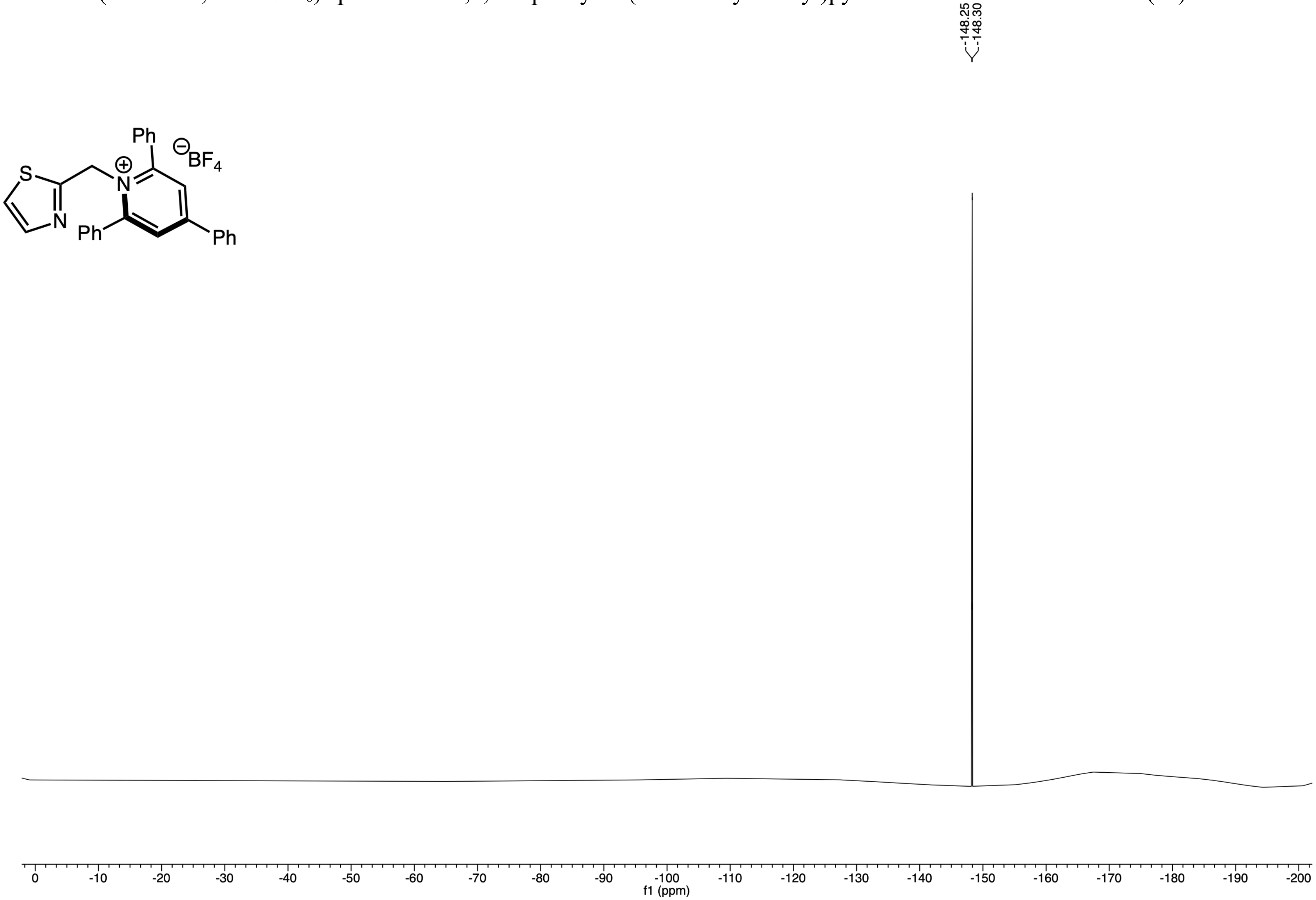

$^{11}B$ NMR (160 MHz, DMSO-$d_6$) spectrum of 2,4,6-triphenyl-1-(thiazol-2-ylmethyl)pyridin-1-ium tetrafluoroborate (**1r**)

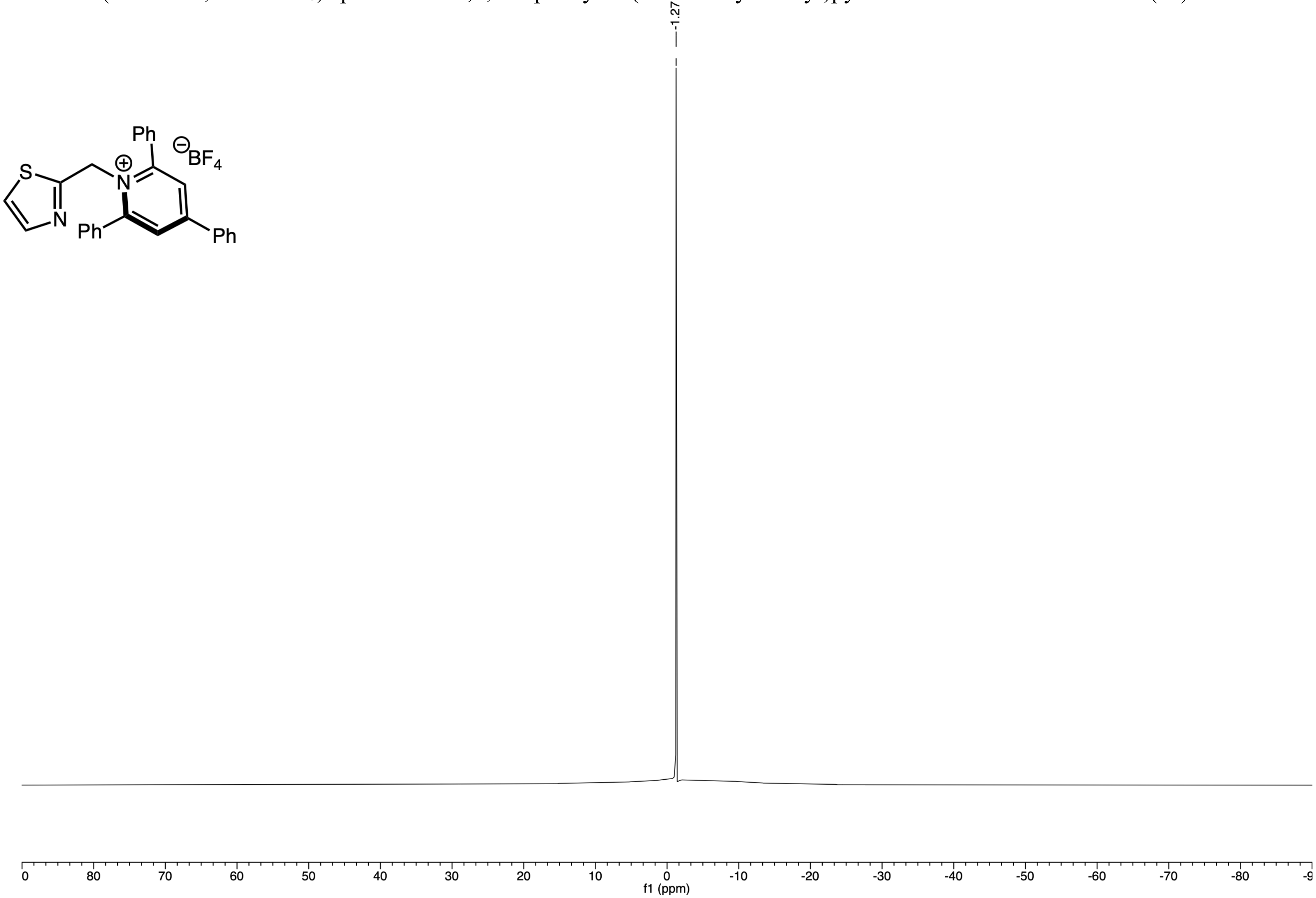

$^1H$ NMR (500 MHz, DMSO-$d_6$) spectrum of 1-(oxazol-2-ylmethyl)-2,4,6-triphenylpyridin-1-ium tetrafluoroborate (**1s**)

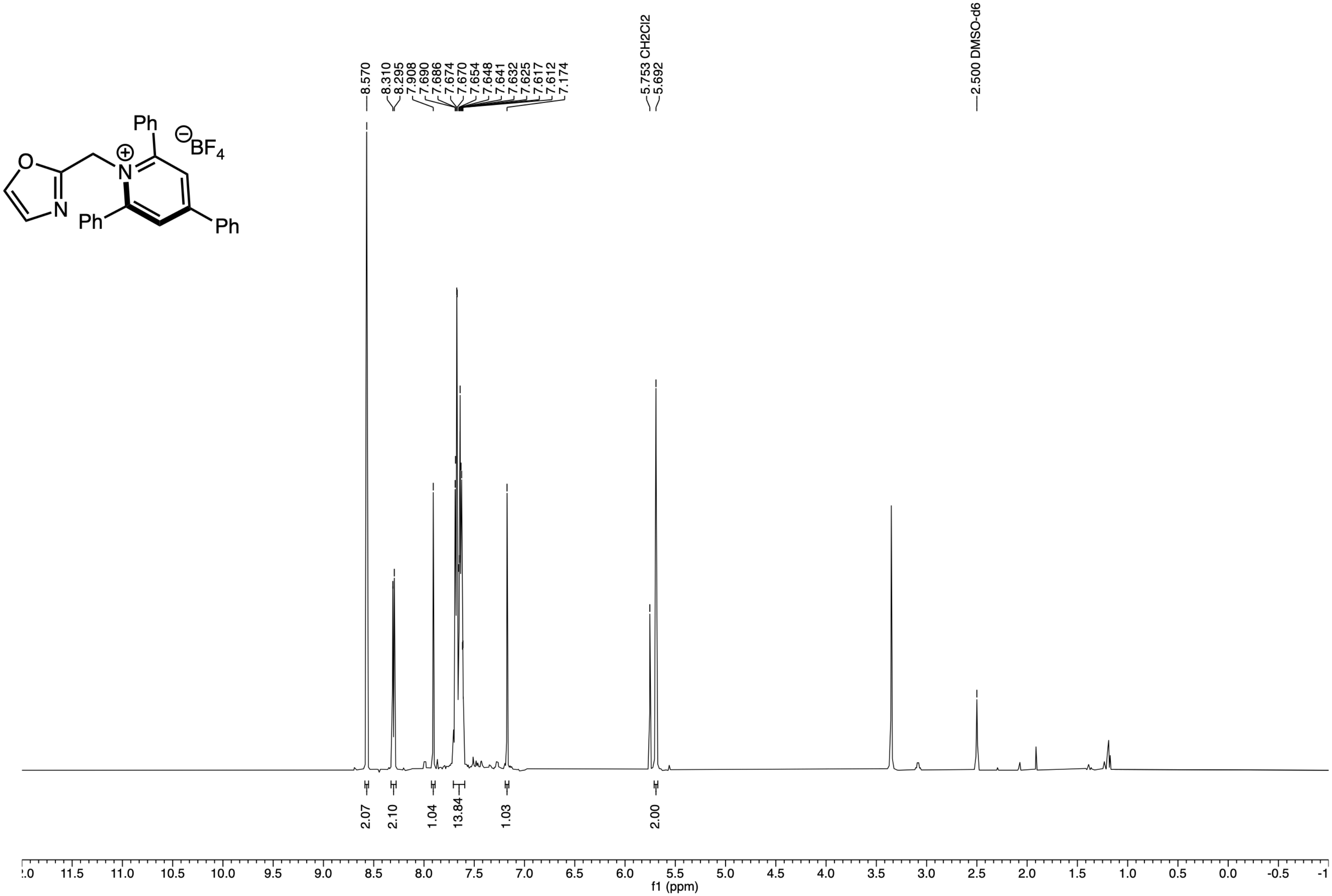

$^{13}C$ NMR (126 MHz, DMSO-$d_6$) spectrum of 1-(oxazol-2-ylmethyl)-2,4,6-triphenylpyridin-1-ium tetrafluoroborate (**1s**)

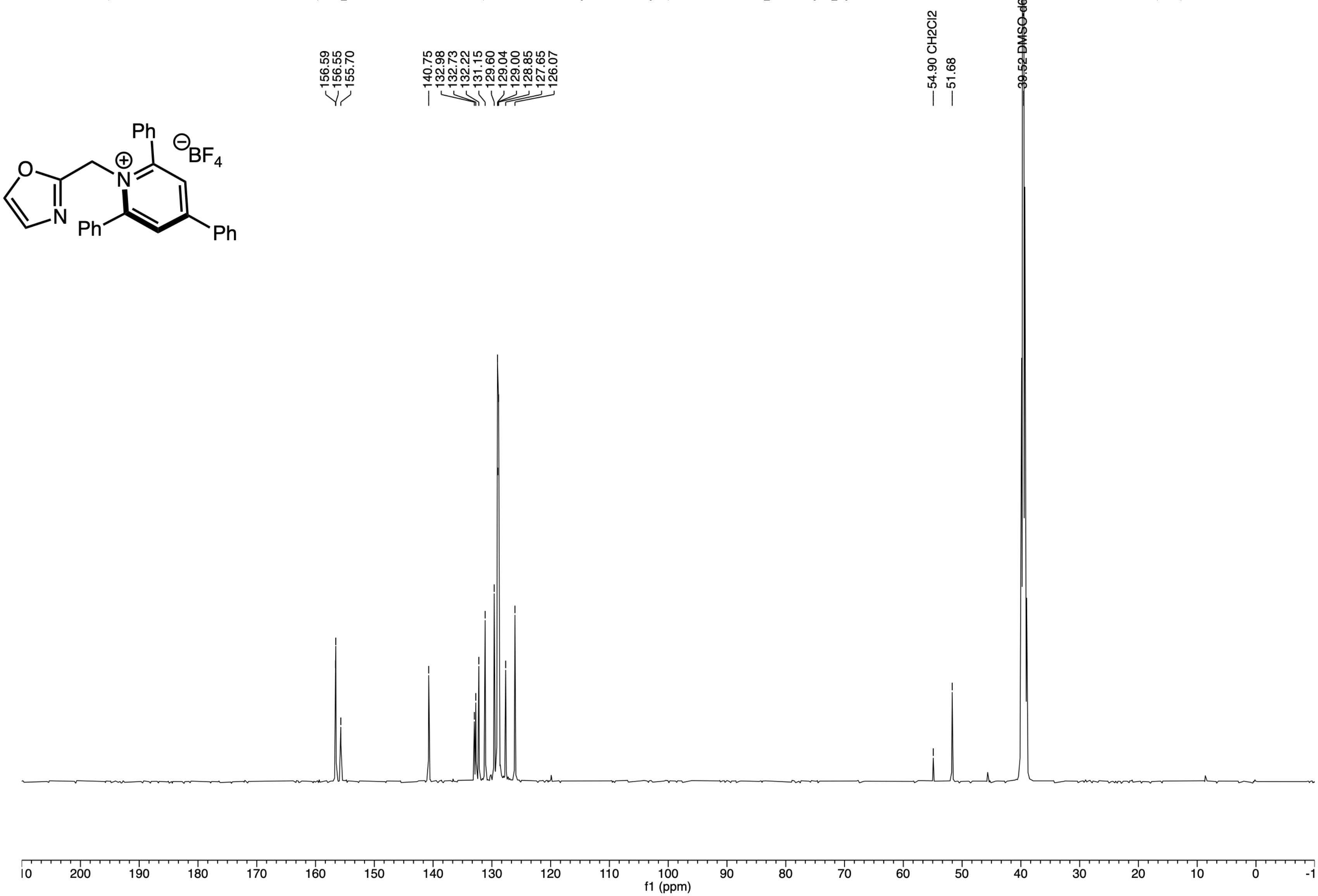

$^{19}F$ NMR (376 MHz, DMSO-$d_6$) spectrum of 1-(oxazol-2-ylmethyl)-2,4,6-triphenylpyridin-1-ium tetrafluoroborate (**1s**)

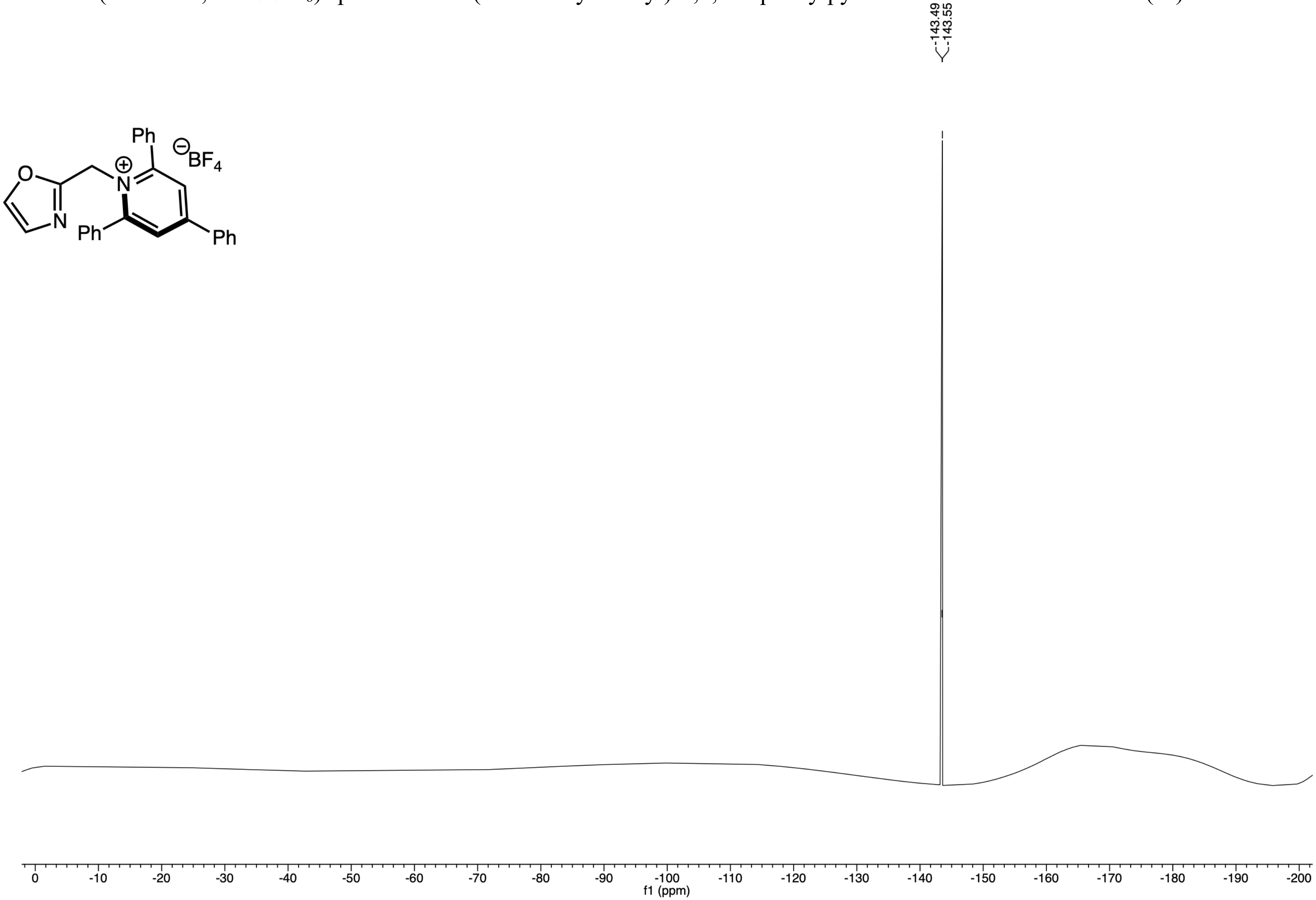

$^{11}B$ NMR (160 MHz, DMSO-$d_6$) spectrum of 1-(oxazol-2-ylmethyl)-2,4,6-triphenylpyridin-1-ium tetrafluoroborate (**1s**)

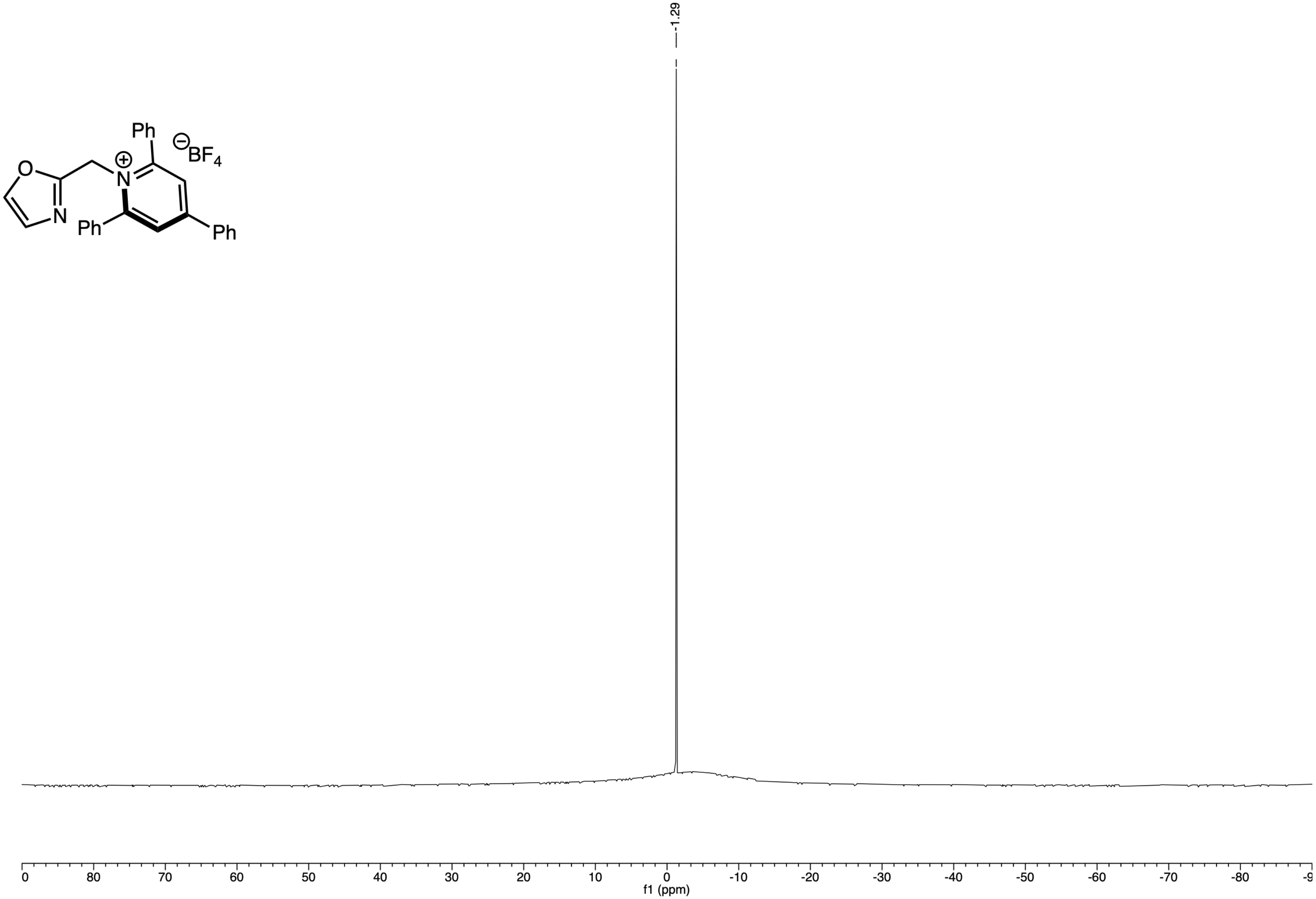

### $^1H$ NMR (500 MHz, DMSO-$d_6$) spectrum of 1-((5-methylisoxazol-3-yl)methyl)-2,4,6-triphenylpyridin-1-ium tetrafluoroborate (**1t**)

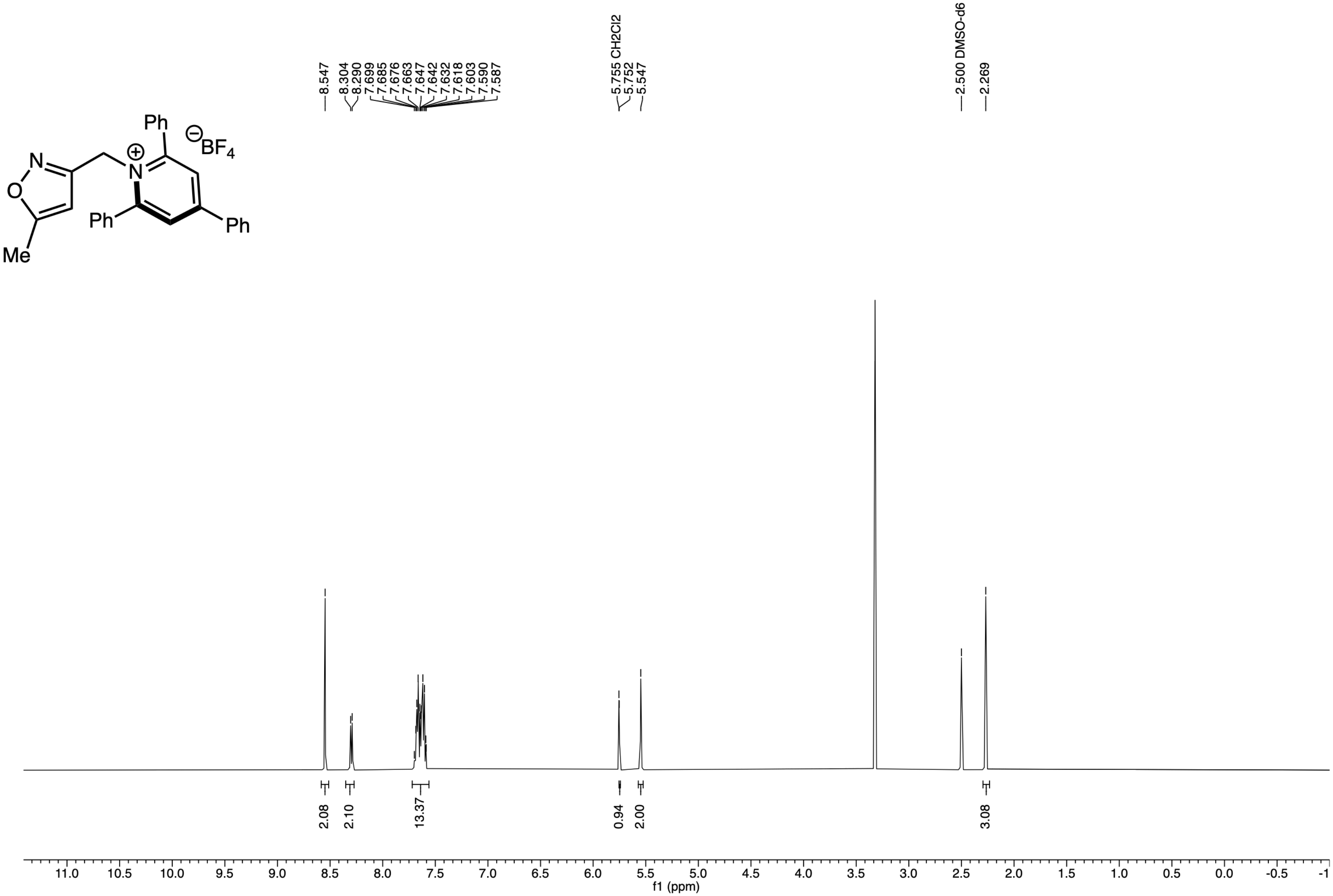

### $^{13}C$ NMR (126 MHz, DMSO-$d_6$) spectrum of 1-((5-methylisoxazol-3-yl)methyl)-2,4,6-triphenylpyridin-1-ium tetrafluoroborate (**1t**)

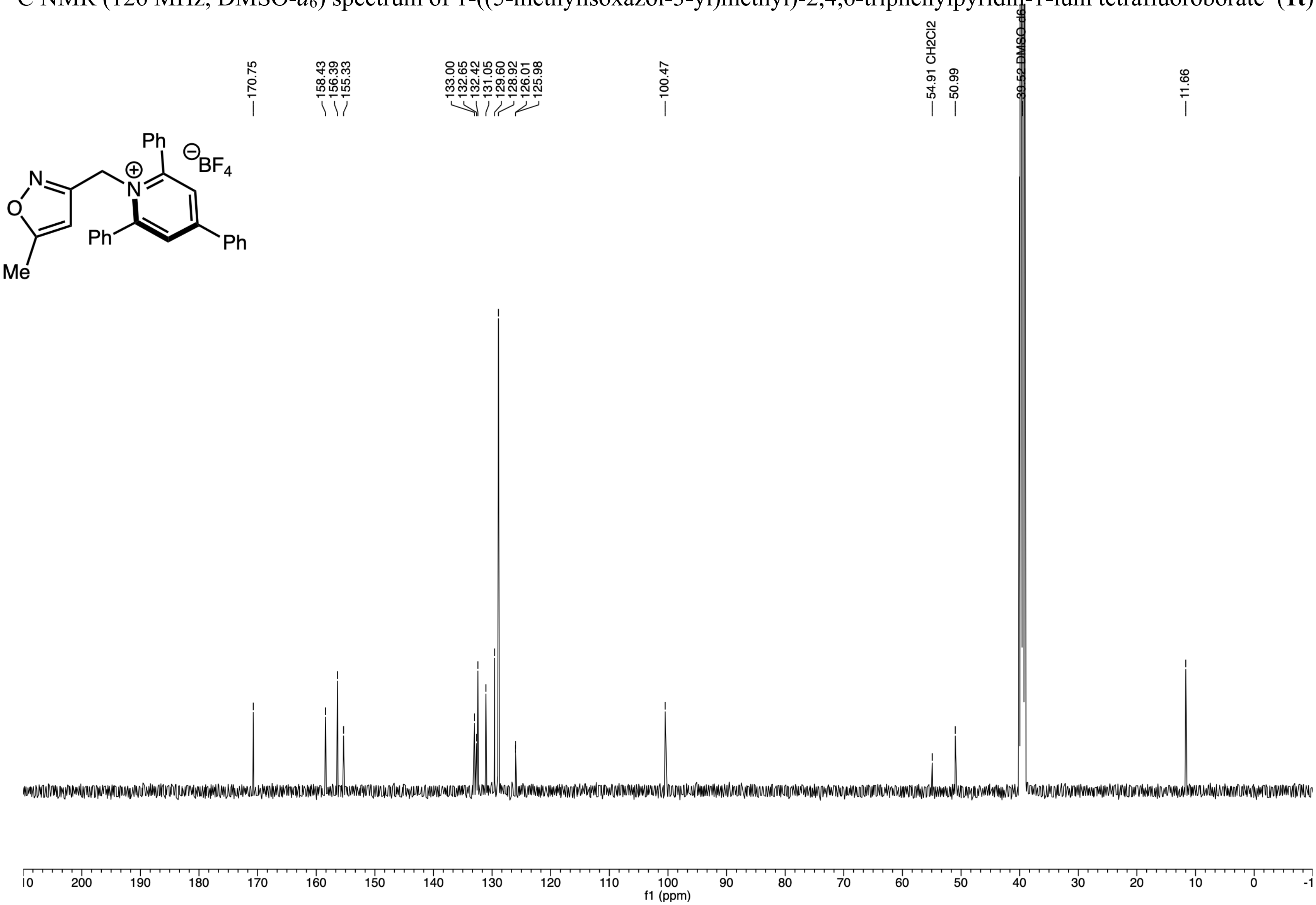

$^{19}F$ NMR (376 MHz, DMSO-$d_6$) spectrum of 1-((5-methylisoxazol-3-yl)methyl)-2,4,6-triphenylpyridin-1-ium tetrafluoroborate (**1t**)

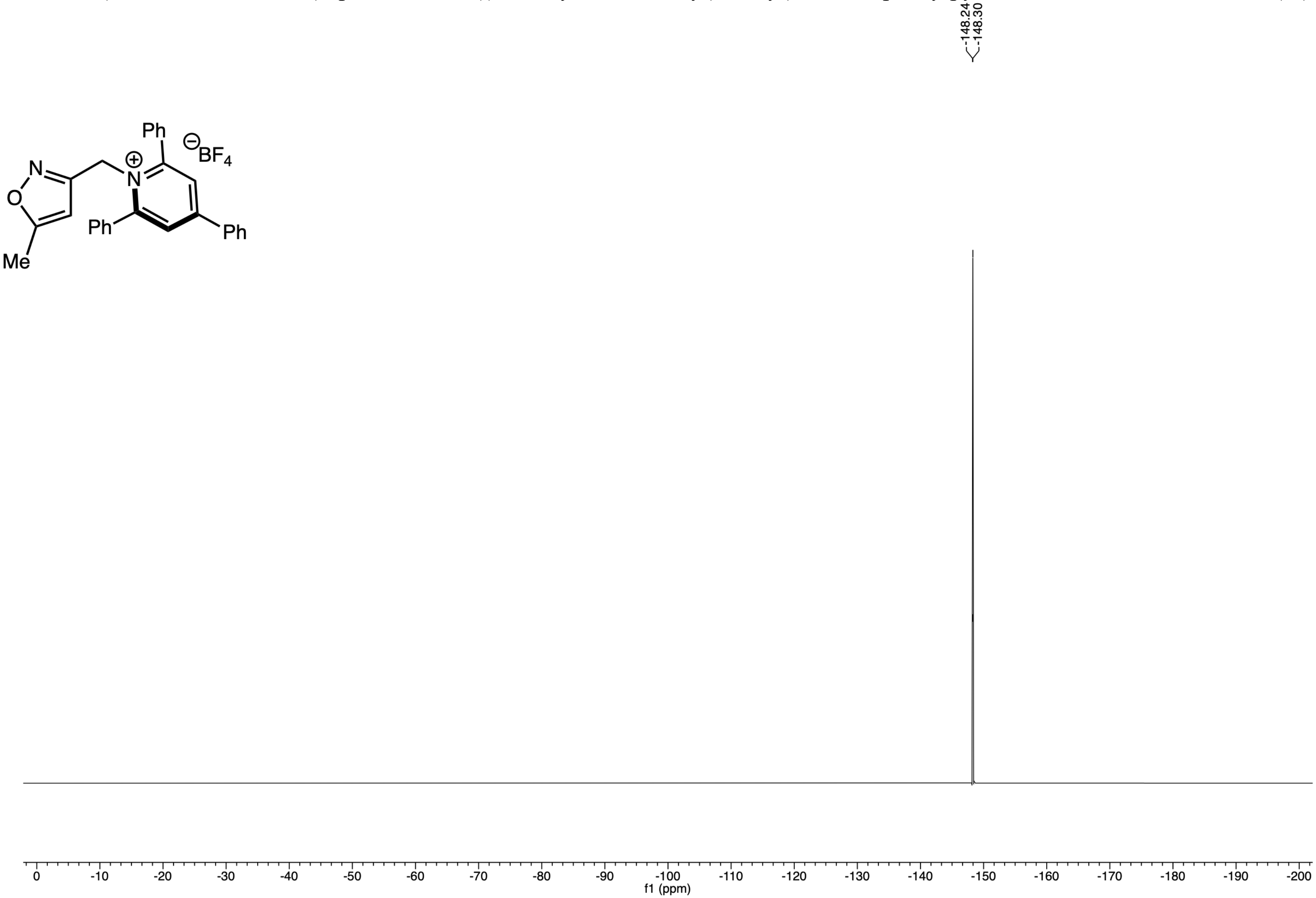

$^{11}B$ NMR (160 MHz, DMSO-$d_6$) spectrum of 1-((5-methylisoxazol-3-yl)methyl)-2,4,6-triphenylpyridin-1-ium tetrafluoroborate (**1t**)

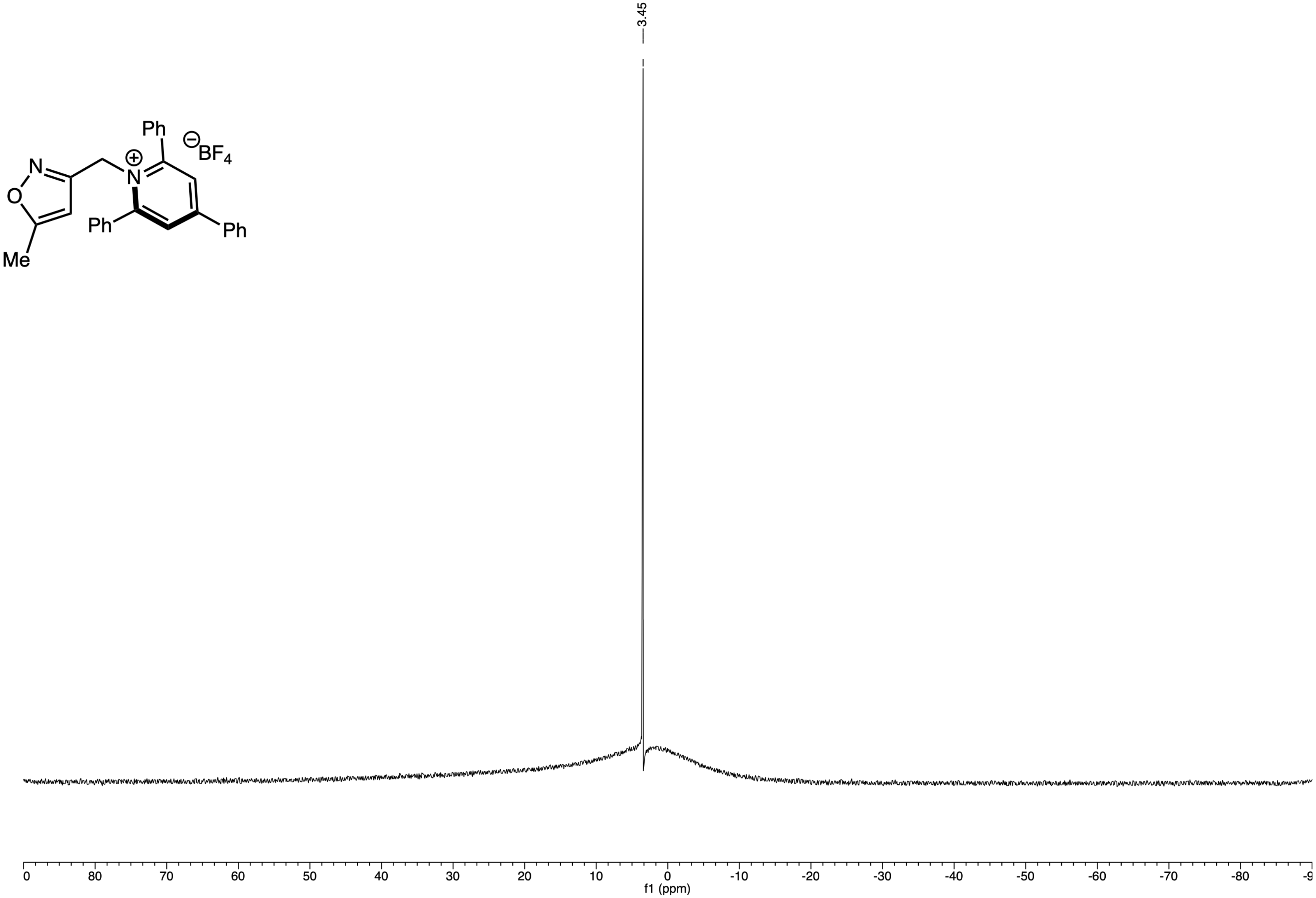

### $^{1}H$ NMR (500 MHz, DMSO-$d_6$) spectrum of 1-((1-methyl-1*H*-pyrazol-5-yl)methyl)-2,4,6-triphenylpyridin-1-ium tetrafluoroborate (**1u**)

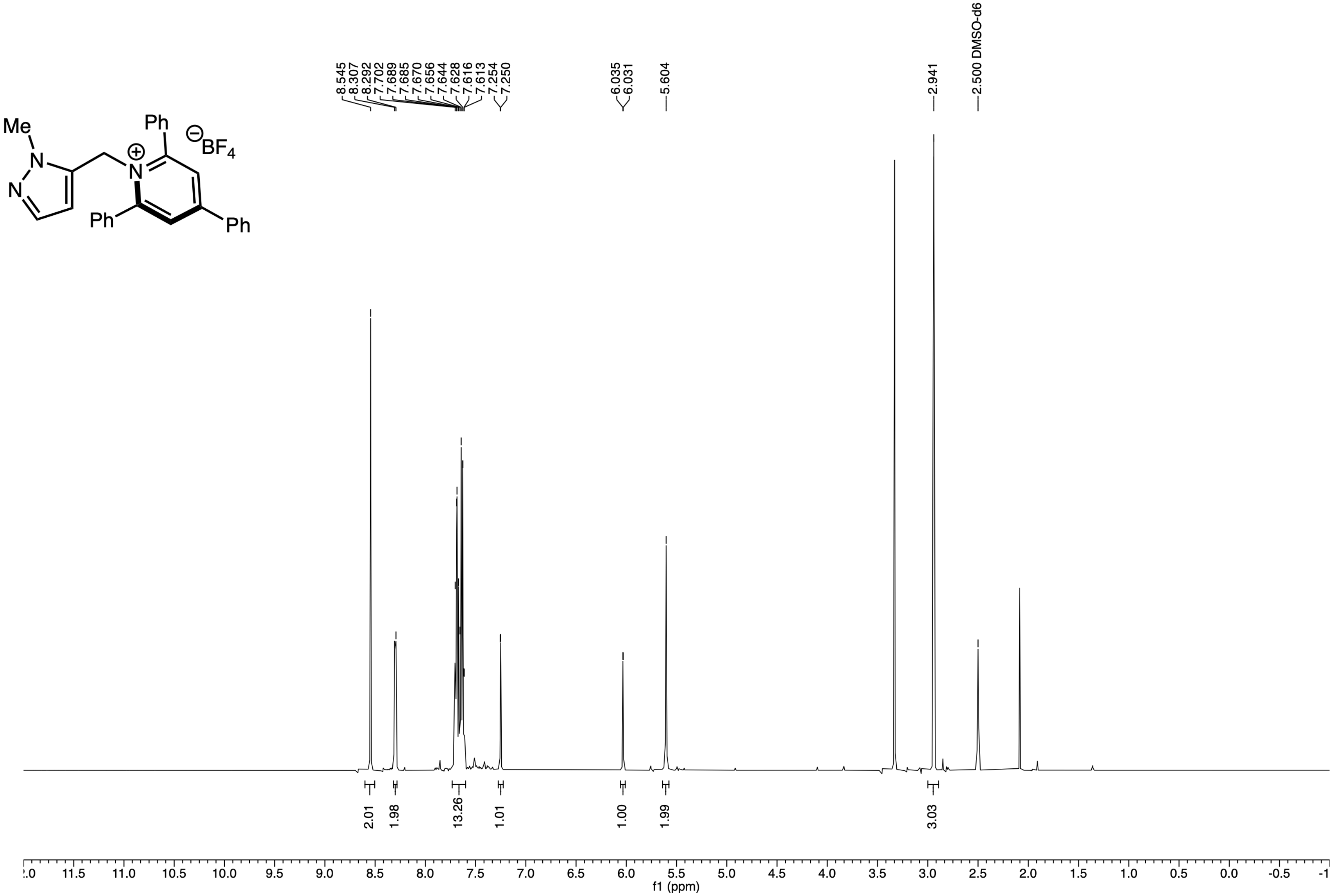

### $^{13}C$ NMR (126 MHz, DMSO-$d_6$) spectrum of 1-((1-methyl-1*H*-pyrazol-5-yl)methyl)-2,4,6-triphenylpyridin-1-ium tetrafluoroborate (**1u**)

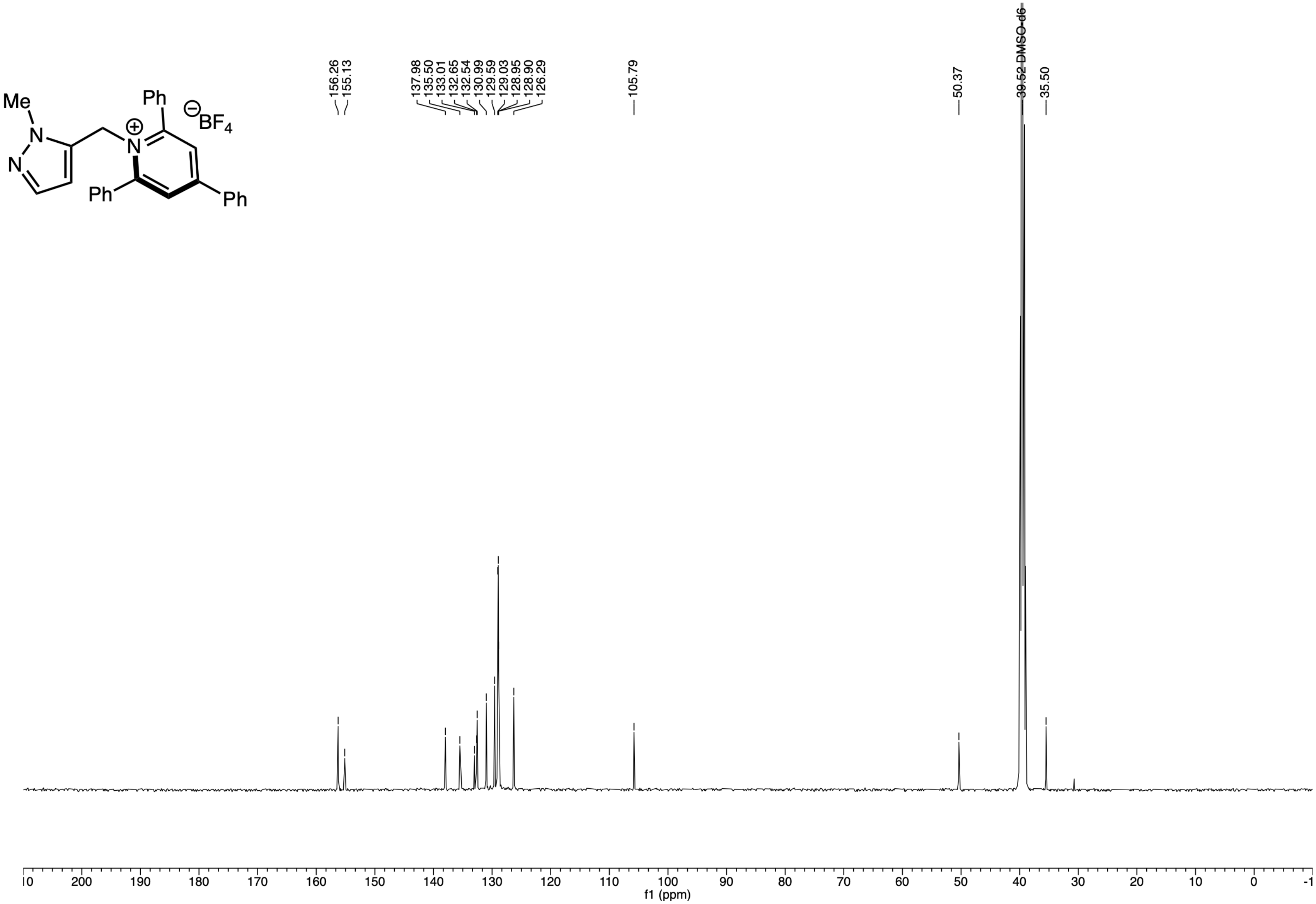

$^{19}F$ NMR (376 MHz, DMSO-$d_6$) spectrum of 1-((1-methyl-1*H*-pyrazol-5-yl)methyl)-2,4,6-triphenylpyridin-1-ium tetrafluoroborate (**1u**)

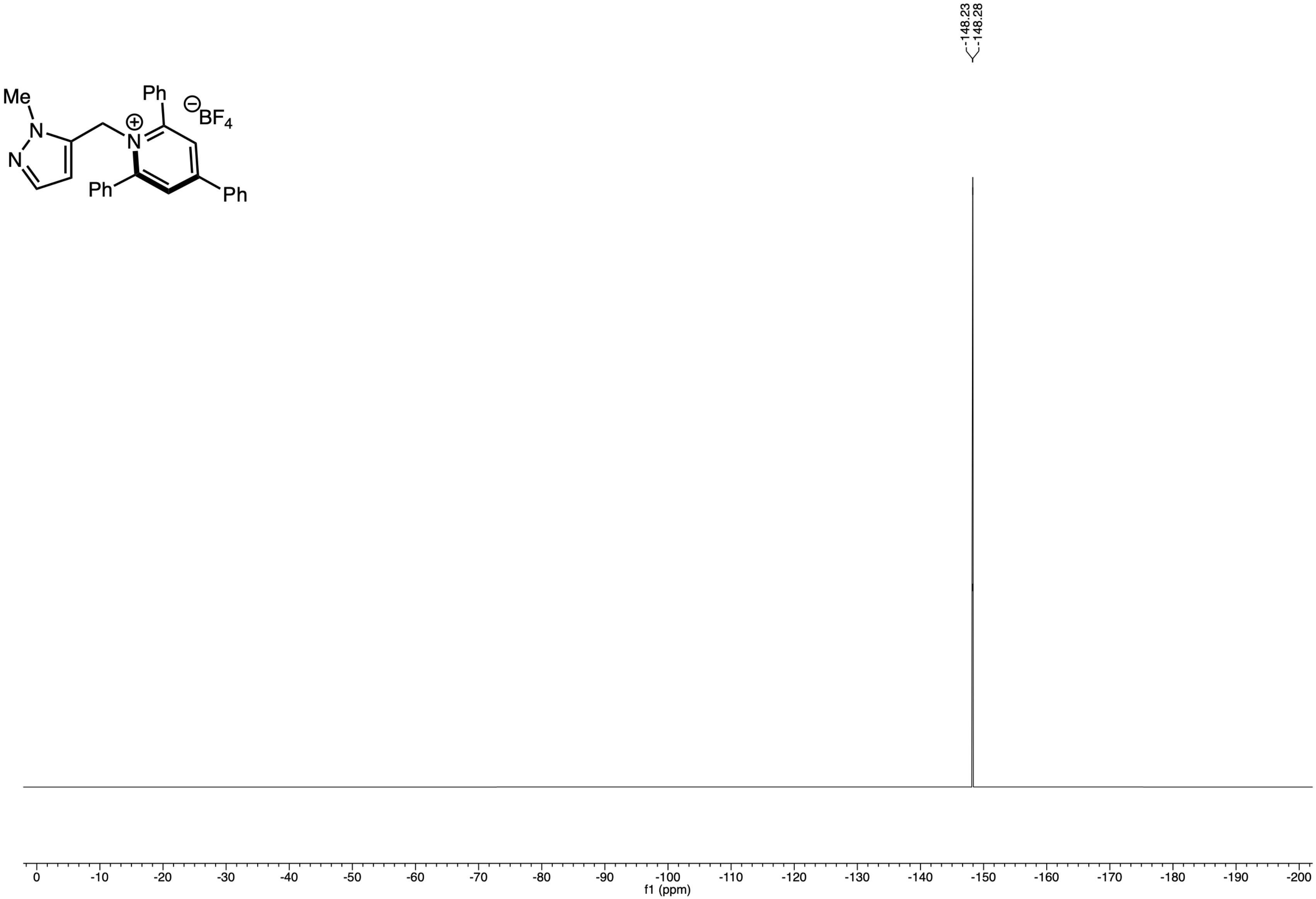

$^{11}B$ NMR (160 MHz, DMSO-$d_6$) spectrum of 1-((1-methyl-1*H*-pyrazol-5-yl)methyl)-2,4,6-triphenylpyridin-1-ium tetrafluoroborate (**1u**)

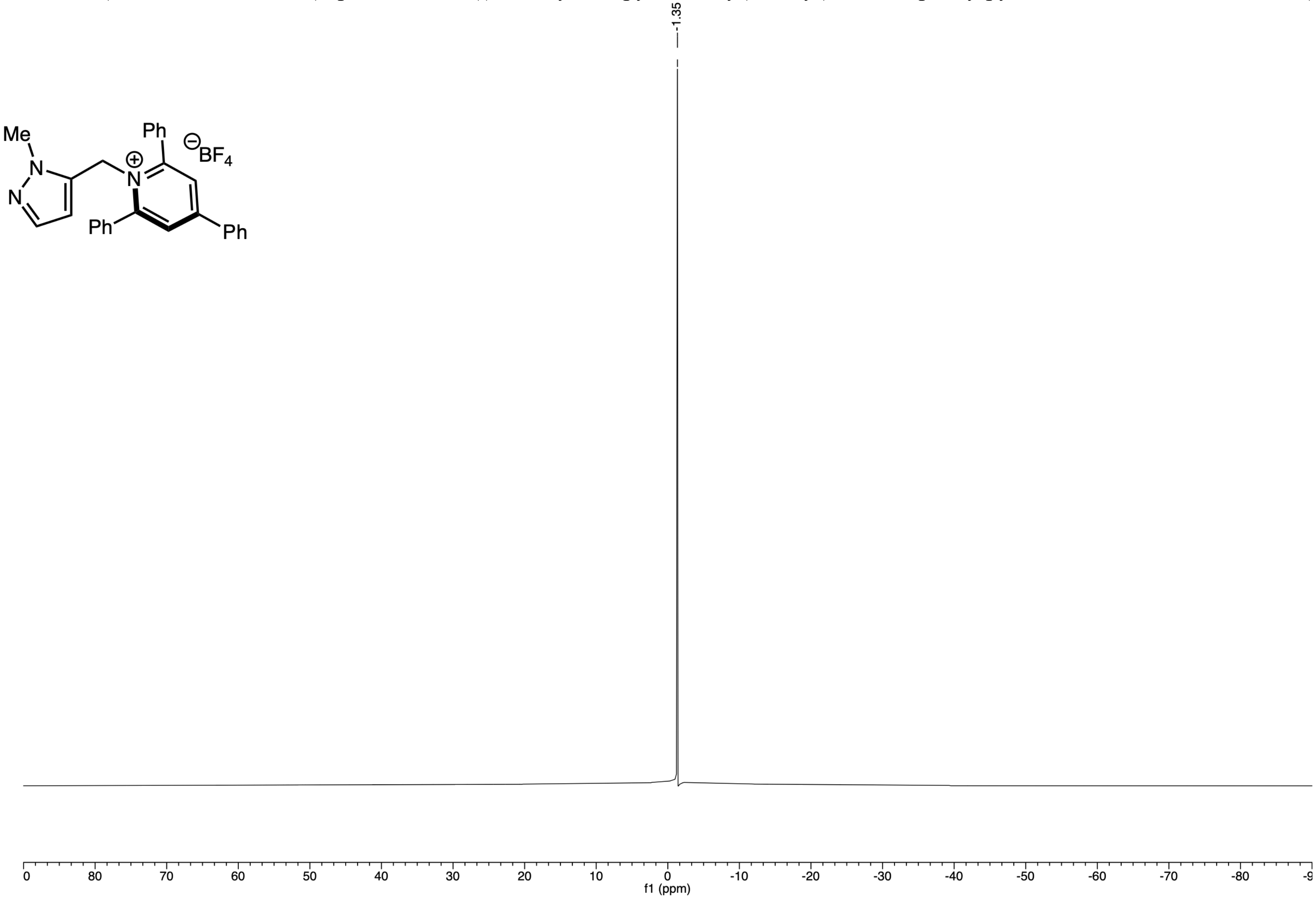

$^1H$ NMR (400 MHz, $D_2O$+HCl) spectrum of 2-amino-3-(6-chloropyridin-3-yl)-2-methylpropanoic acid (**3a**)

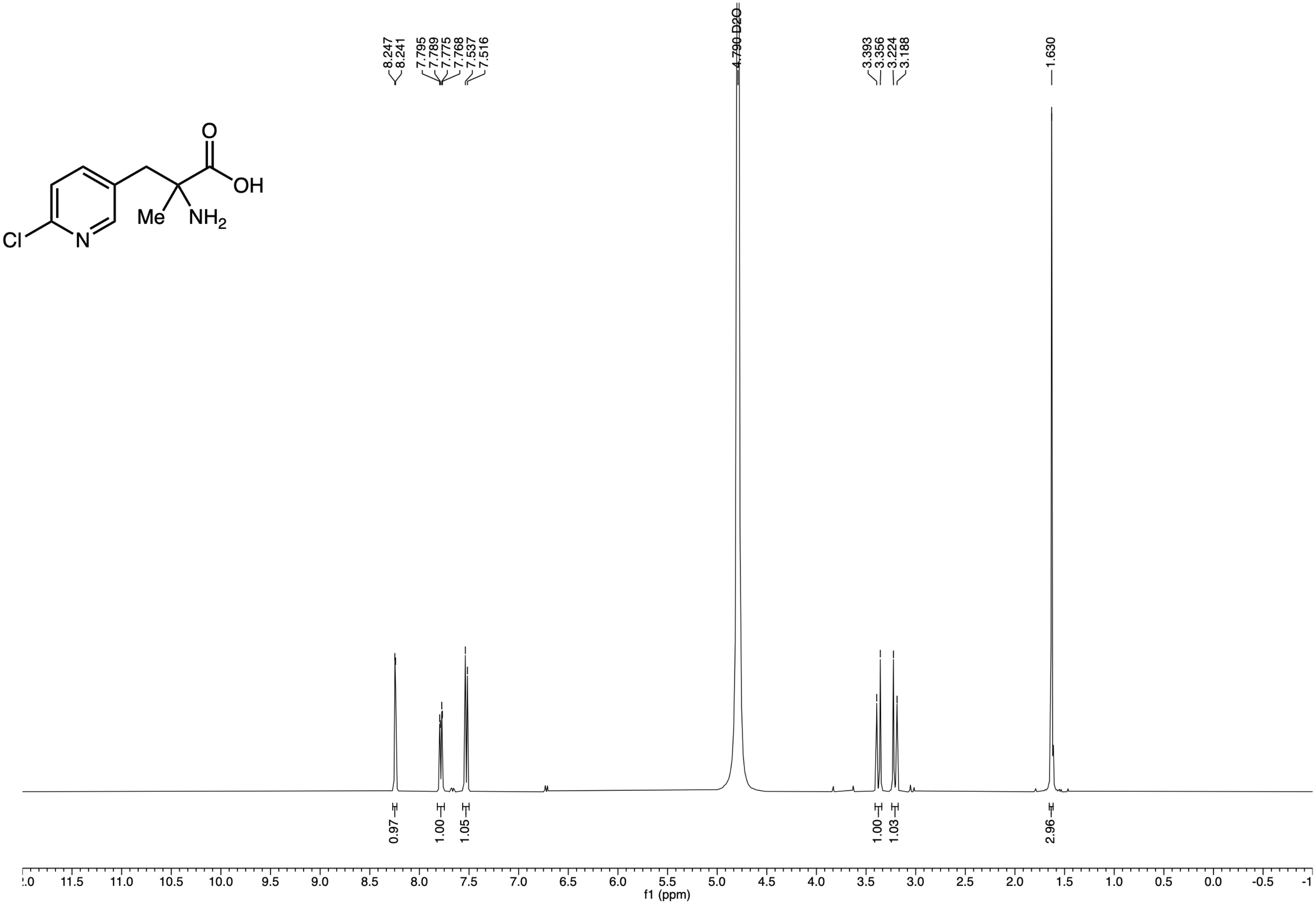

### $^{13}C$ NMR (100 MHz, $D_2O$+HCl) spectrum of 2-amino-3-(6-chloropyridin-3-yl)-2-methylpropanoic acid (**3a**)

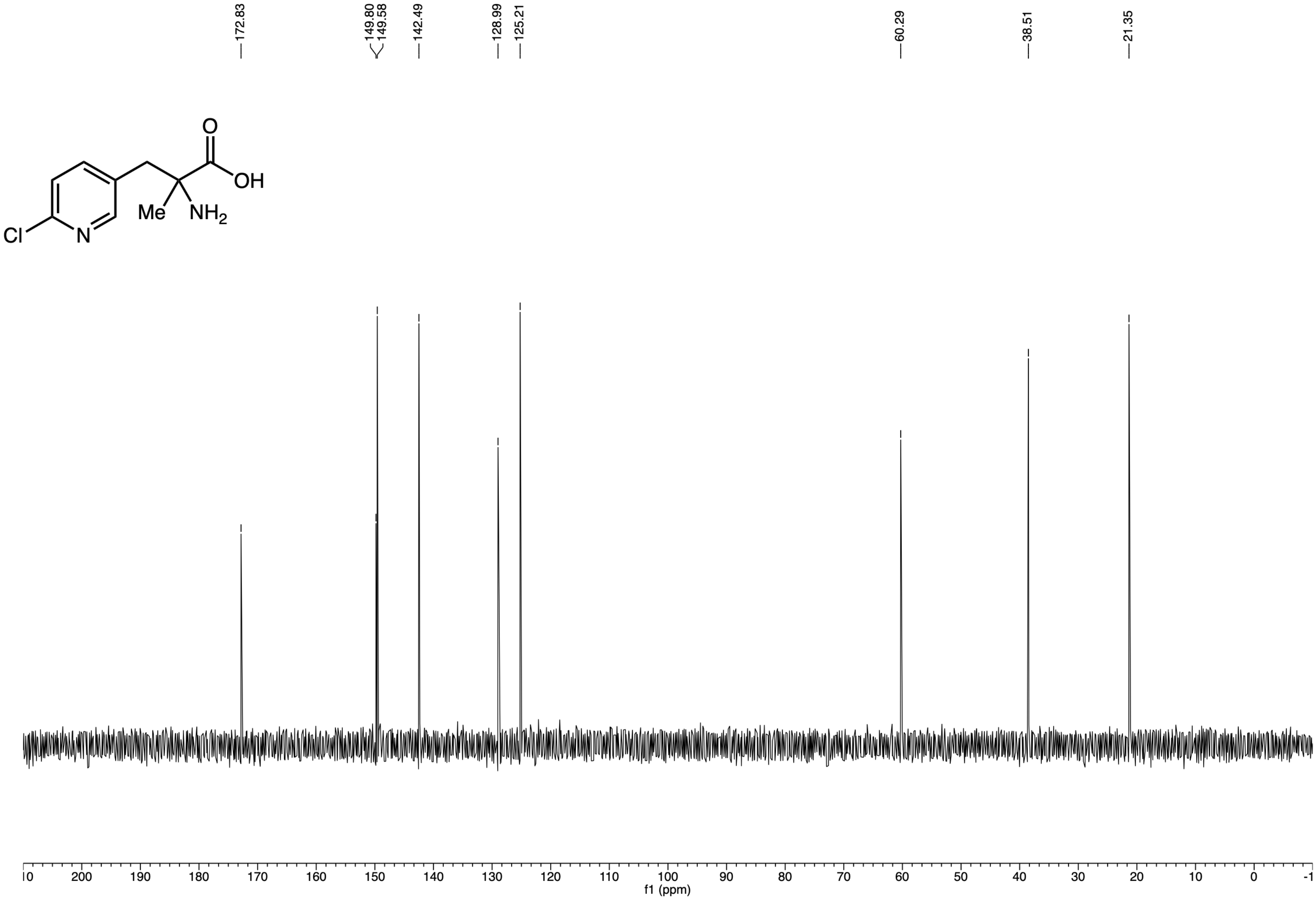

$^1H$ NMR (400 MHz, $D_2O$+HCl) spectrum of 2-amino-2-methyl-3-(pyridin-3-yl)propanoic acid (**3b**)

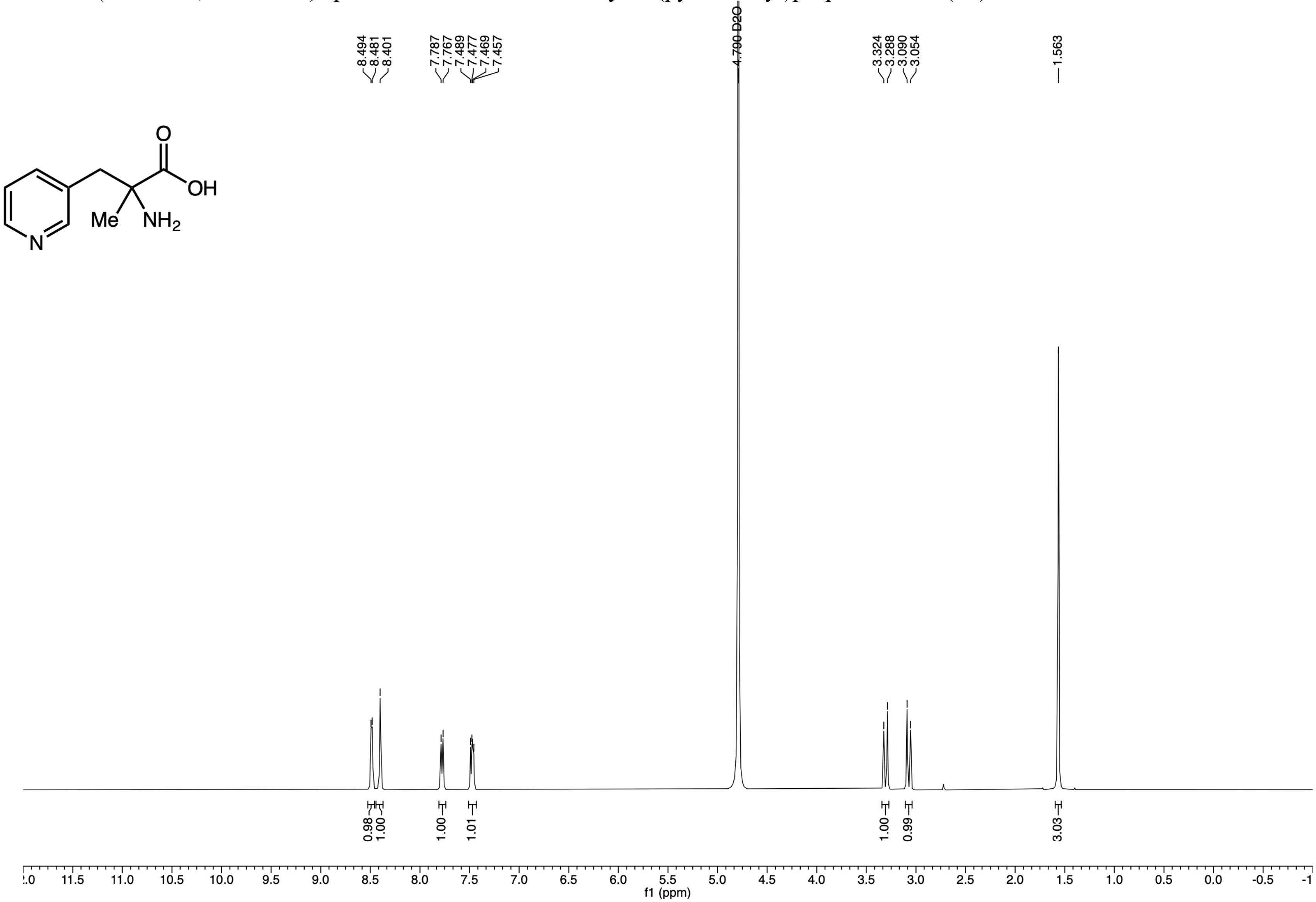

$^{13}C$ NMR (100 MHz, $D_2O$+HCl) spectrum of 2-amino-2-methyl-3-(pyridin-3-yl)propanoic acid (**3b**)

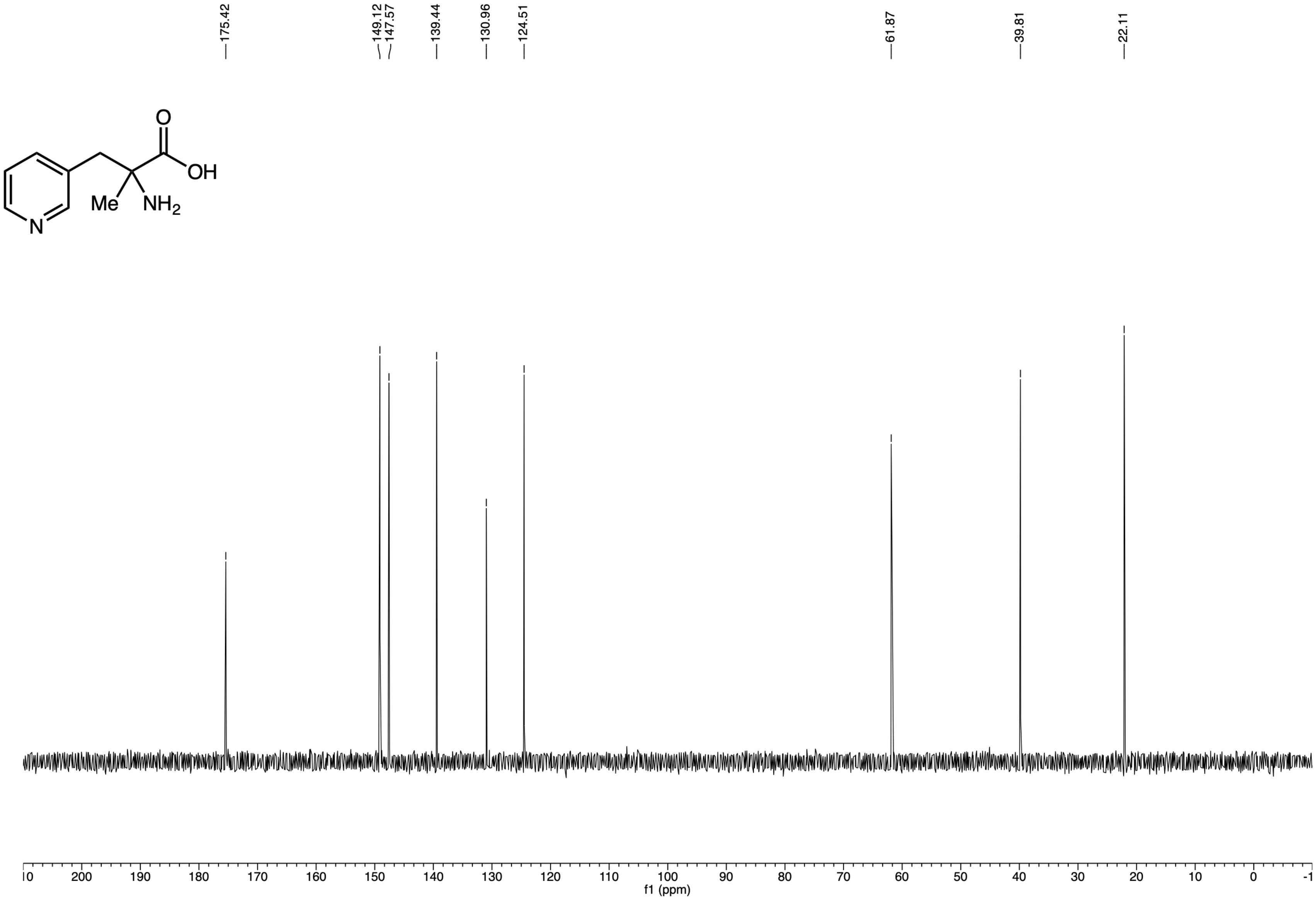

$^1H$ NMR (500 MHz, $D_2O$+HCl) spectrum of 2-amino-3-(6-methoxypyridin-3-yl)-2-methylpropanoic acid (**3c**)

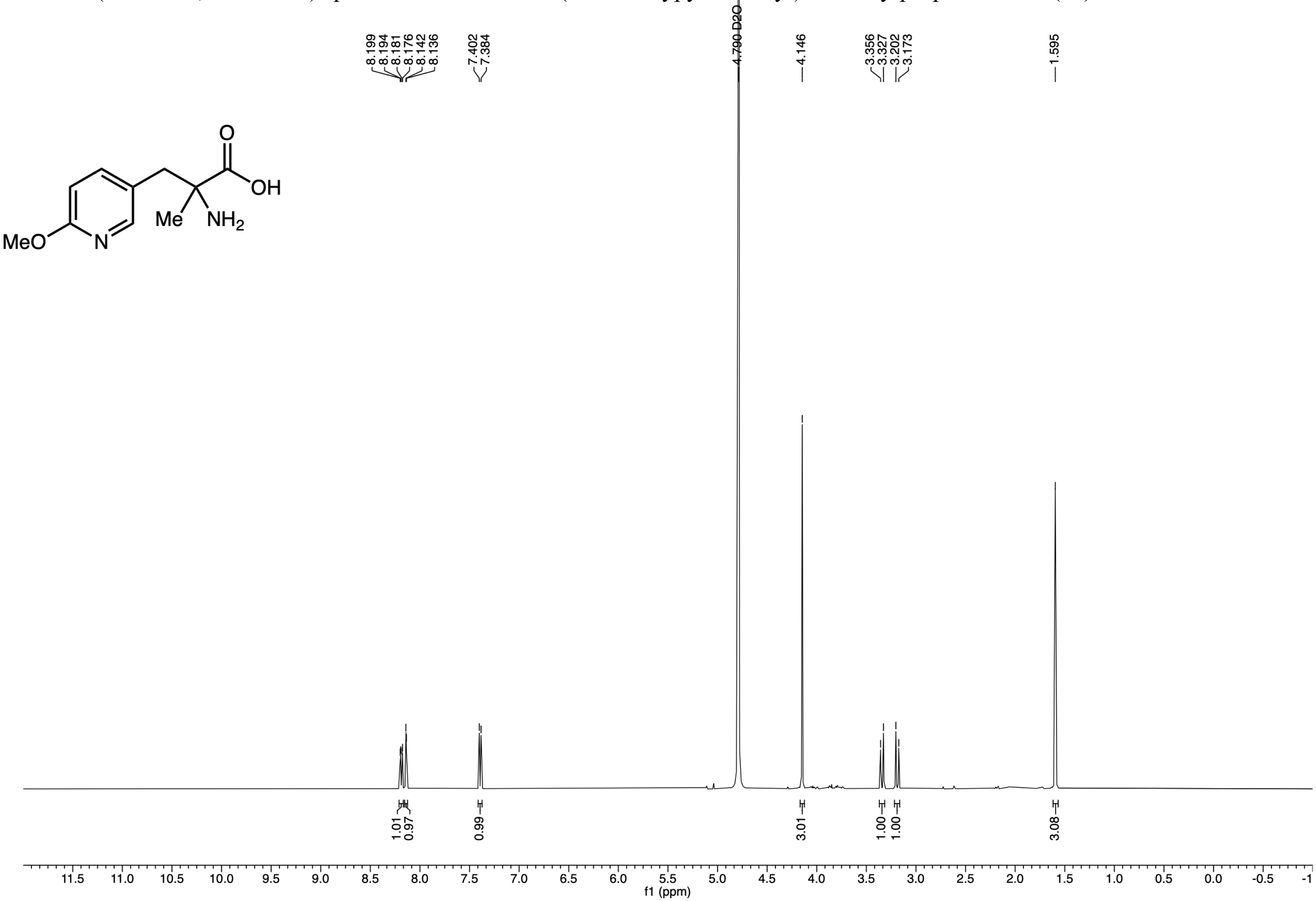

$^{13}C$ NMR (126 MHz, $D_2O$+HCl) spectrum of 2-amino-3-(6-methoxypyridin-3-yl)-2-methylpropanoic acid (**3c**)

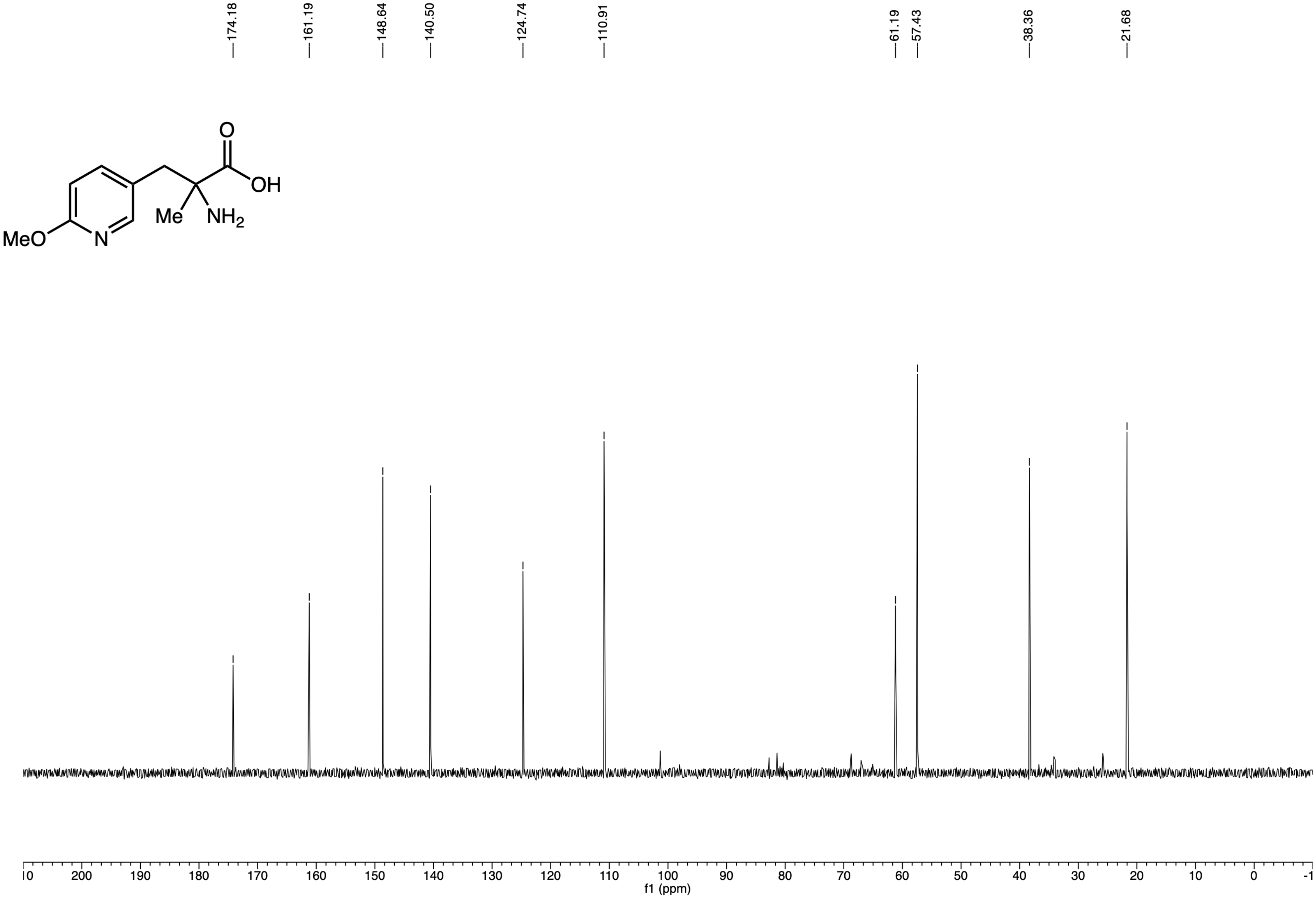

### $^1H$ NMR (400 MHz, $D_2O$+HCl) spectrum of 2-amino-2-methyl-3-(2-methylpyridin-3-yl)propanoic acid (**3d**)

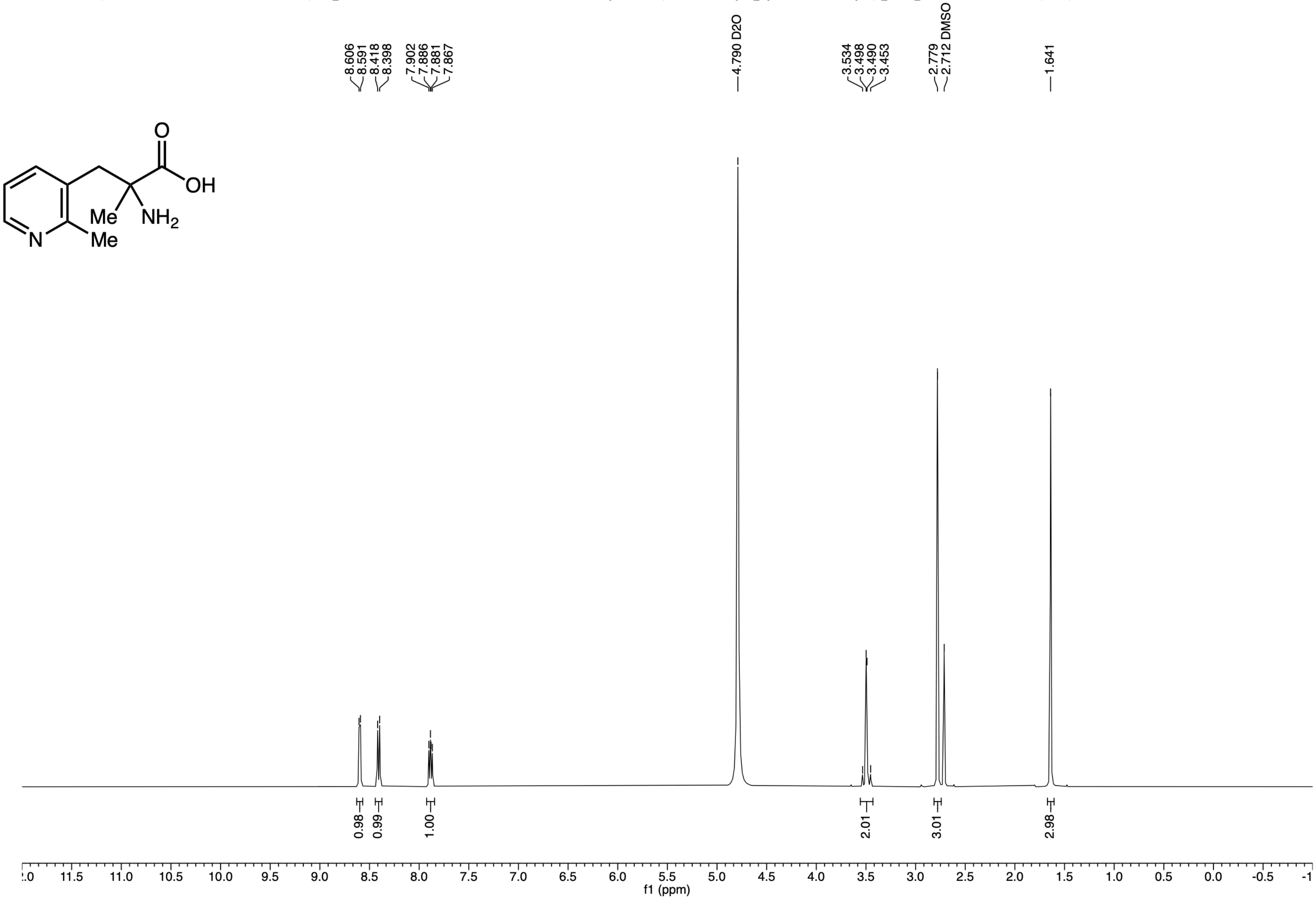

$^{13}C$ NMR (100 MHz, $D_2O$+HCl) spectrum of 2-amino-2-methyl-3-(2-methylpyridin-3-yl)propanoic acid (**3d**)

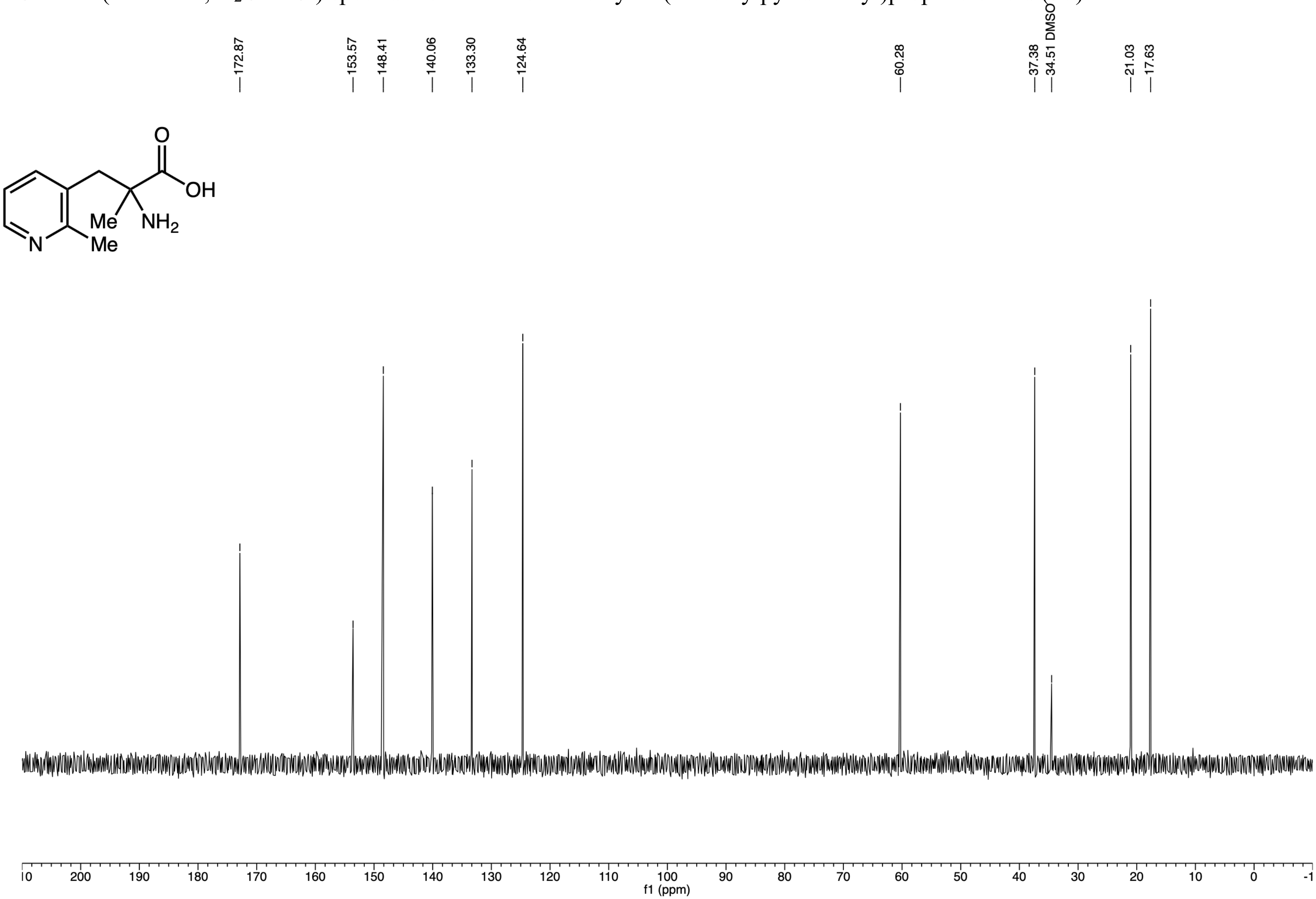

$^1H$ NMR (400 MHz, $D_2O$+HCl) spectrum of 2-amino-2-methyl-3-(5-methylpyridin-3-yl)propanoic acid (**3e**)

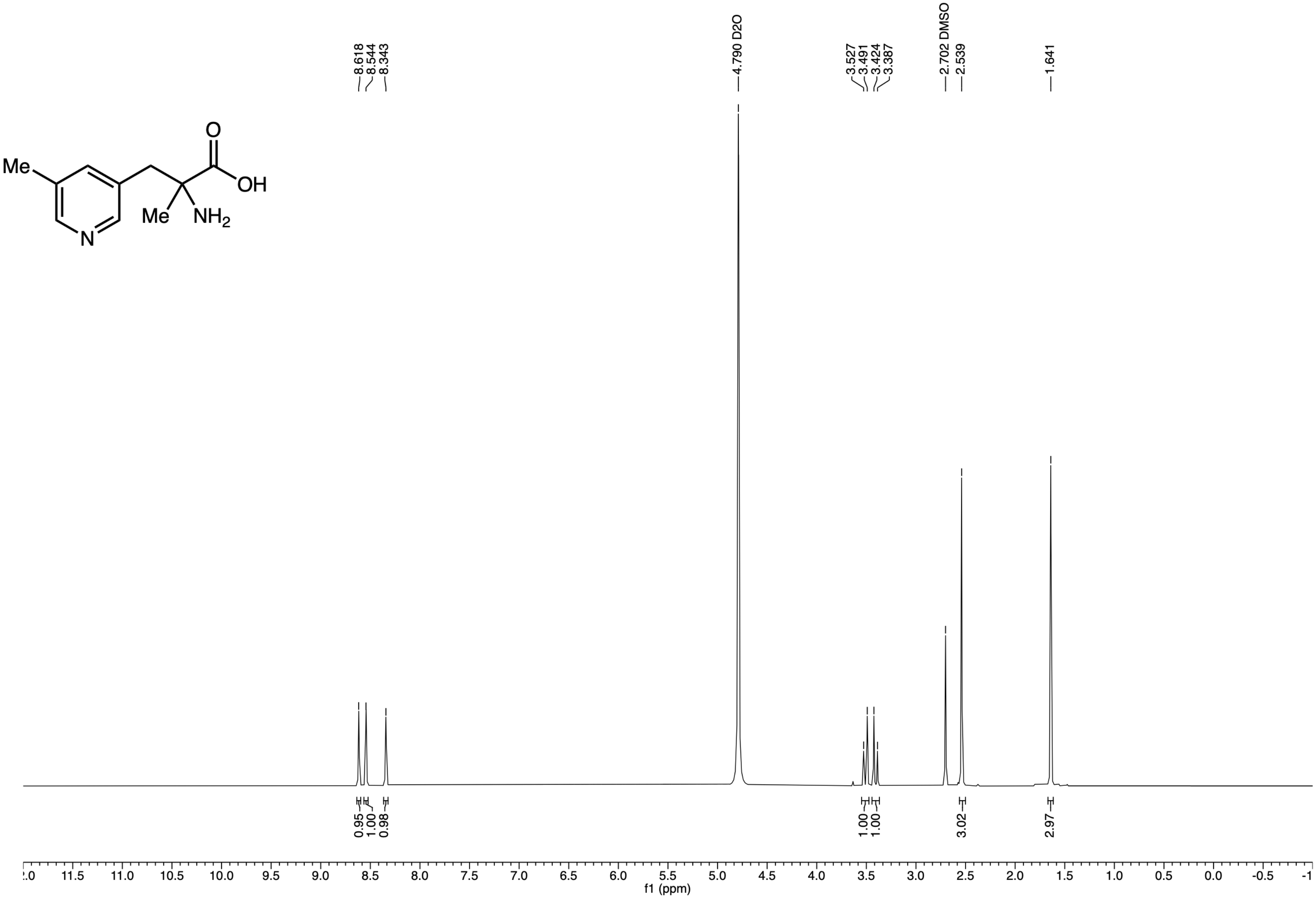

$^{13}C$ NMR (100 MHz, $D_2O$+HCl) spectrum of 2-amino-2-methyl-3-(5-methylpyridin-3-yl)propanoic acid (**3e**)

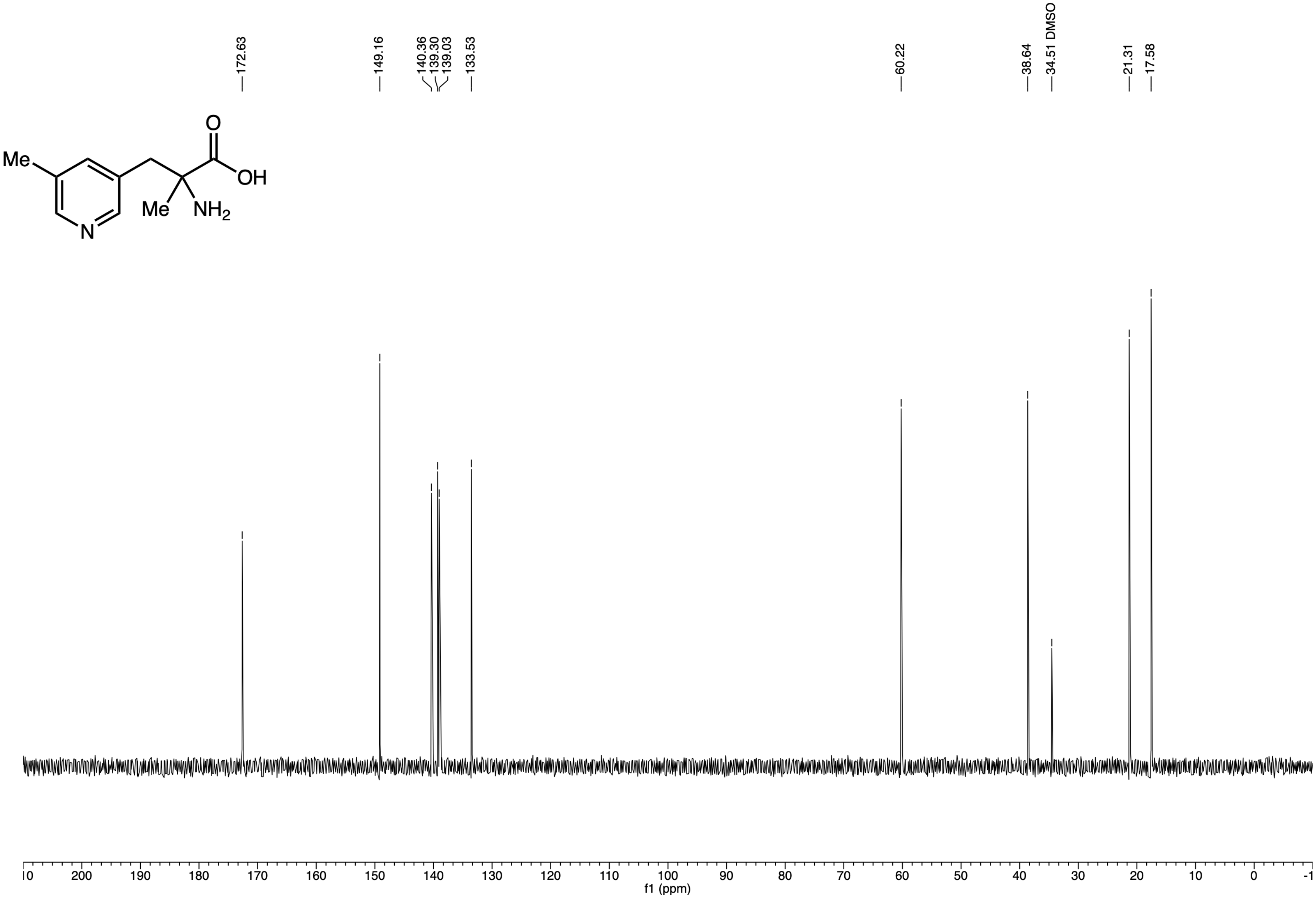

$^1H$ NMR (400 MHz, $D_2O$+HCl) spectrum of 2-amino-2-methyl-3-(6-methylpyridin-3-yl)propanoic acid (**3f**)

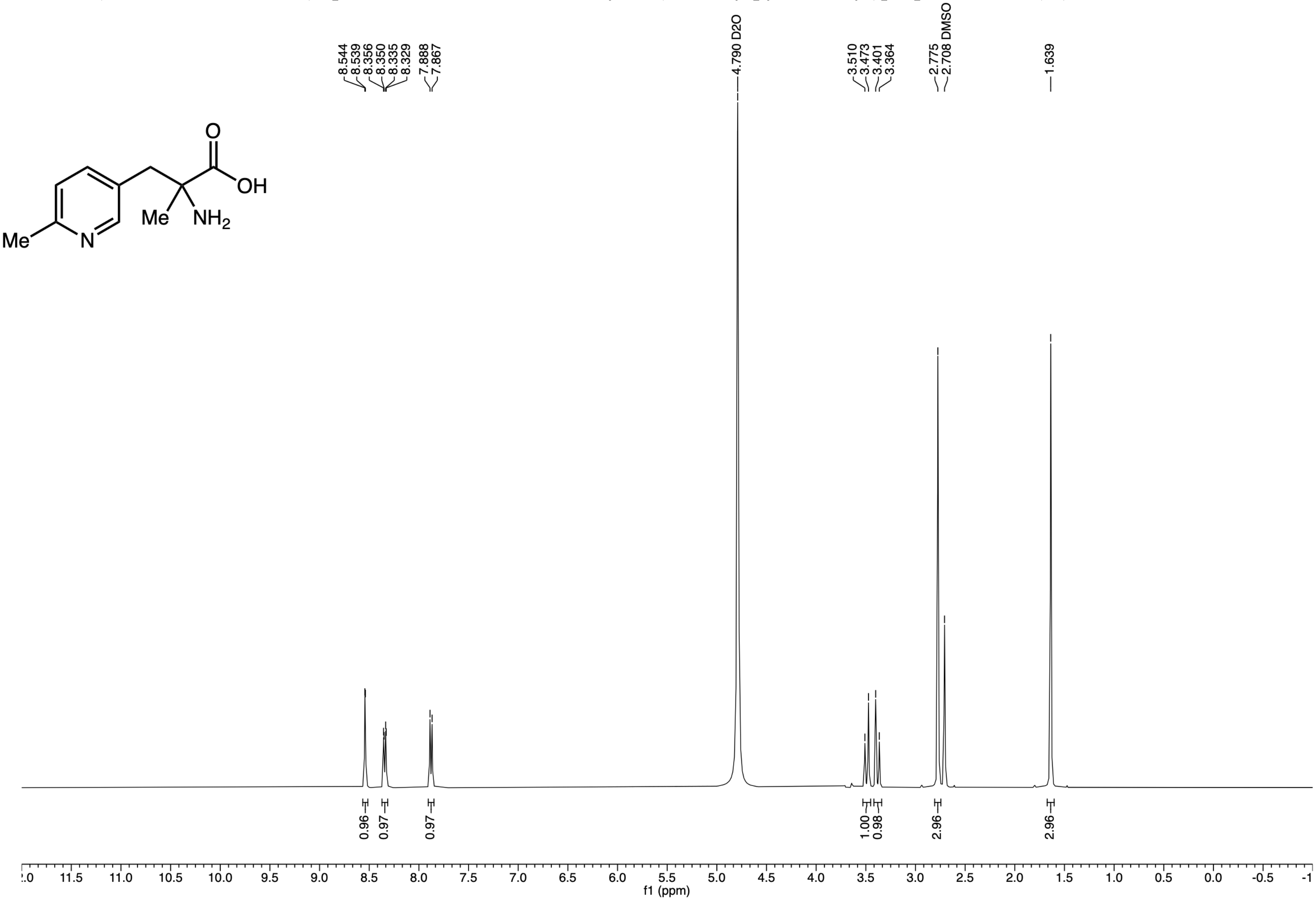

$^{13}C$ NMR (100 MHz, $D_2O$+HCl) spectrum of 2-amino-2-methyl-3-(6-methylpyridin-3-yl)propanoic acid (**3f**)

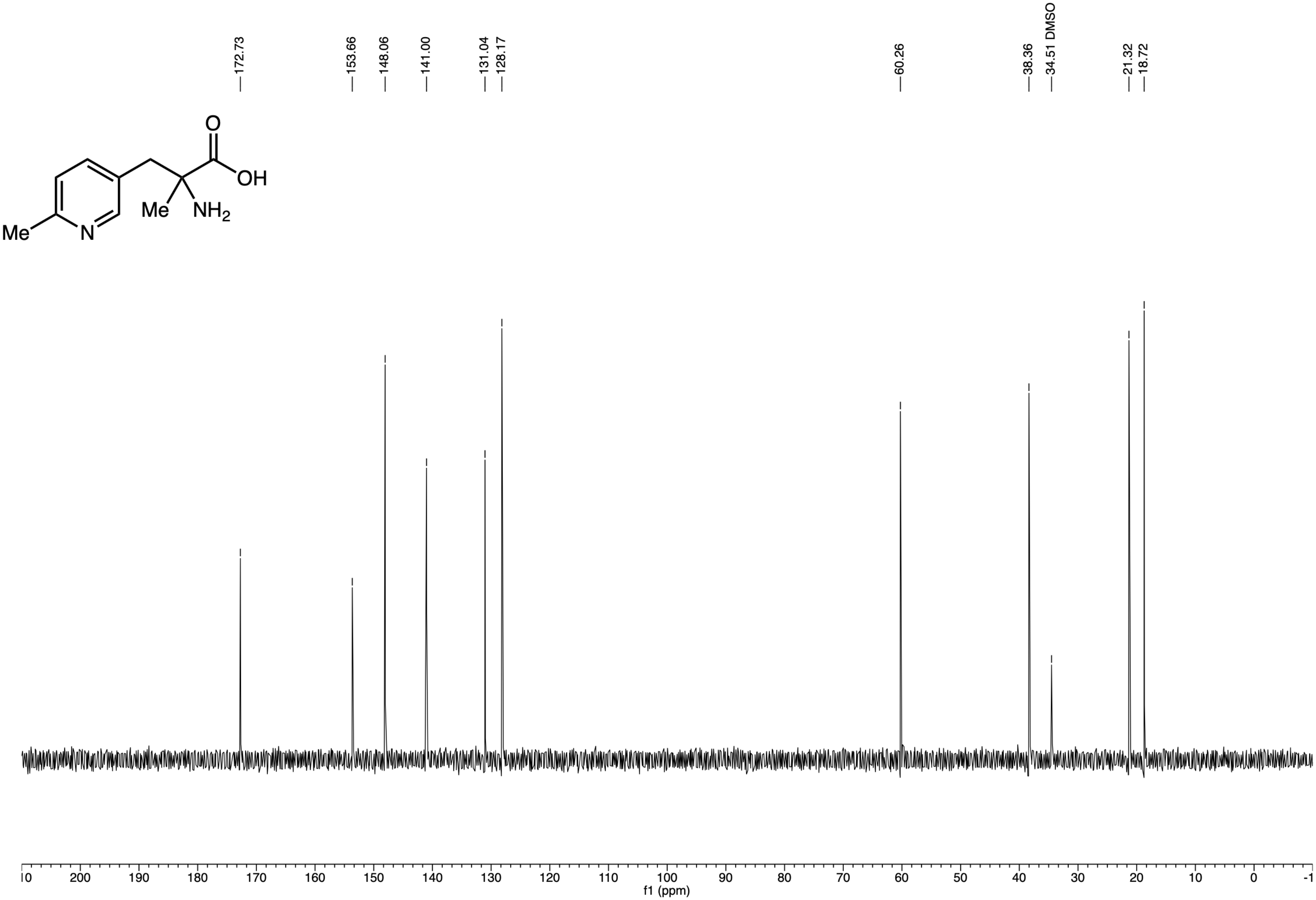

$^1H$ NMR (400 MHz, $D_2O$+HCl) spectrum of 2-amino-2-methyl-3-(pyridin-4-yl)propanoic acid (**3g**)

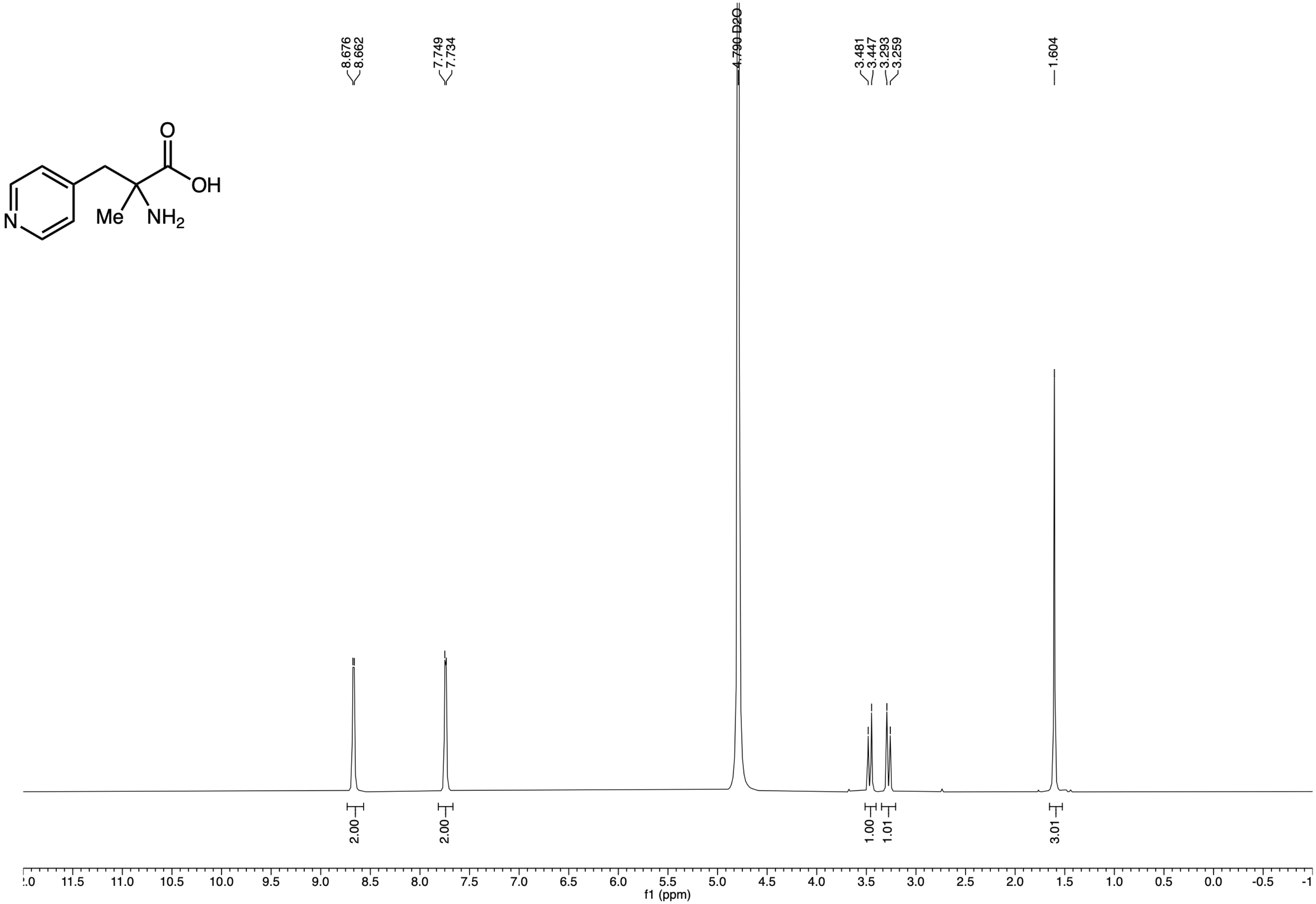

$^{13}C$ NMR (100 MHz, $D_2O$+HCl) spectrum of 2-amino-2-methyl-3-(pyridin-4-yl)propanoic acid (**3g**)

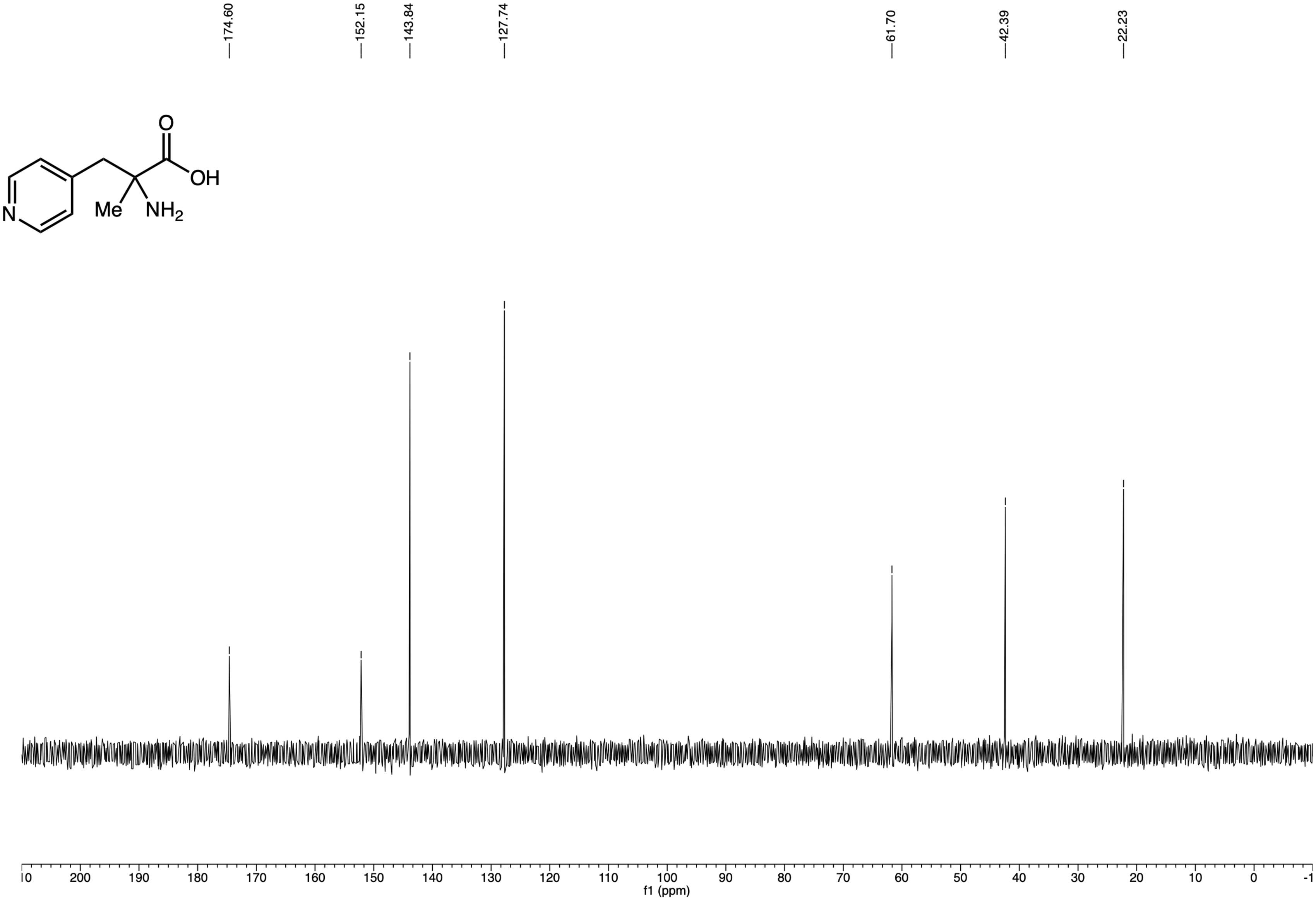

$^{1}H$ NMR (400 MHz, $D_2O$+HCl) spectrum of 2-amino-2-methyl-3-(2-methylpyridin-4-yl)propanoic acid (**3h**)

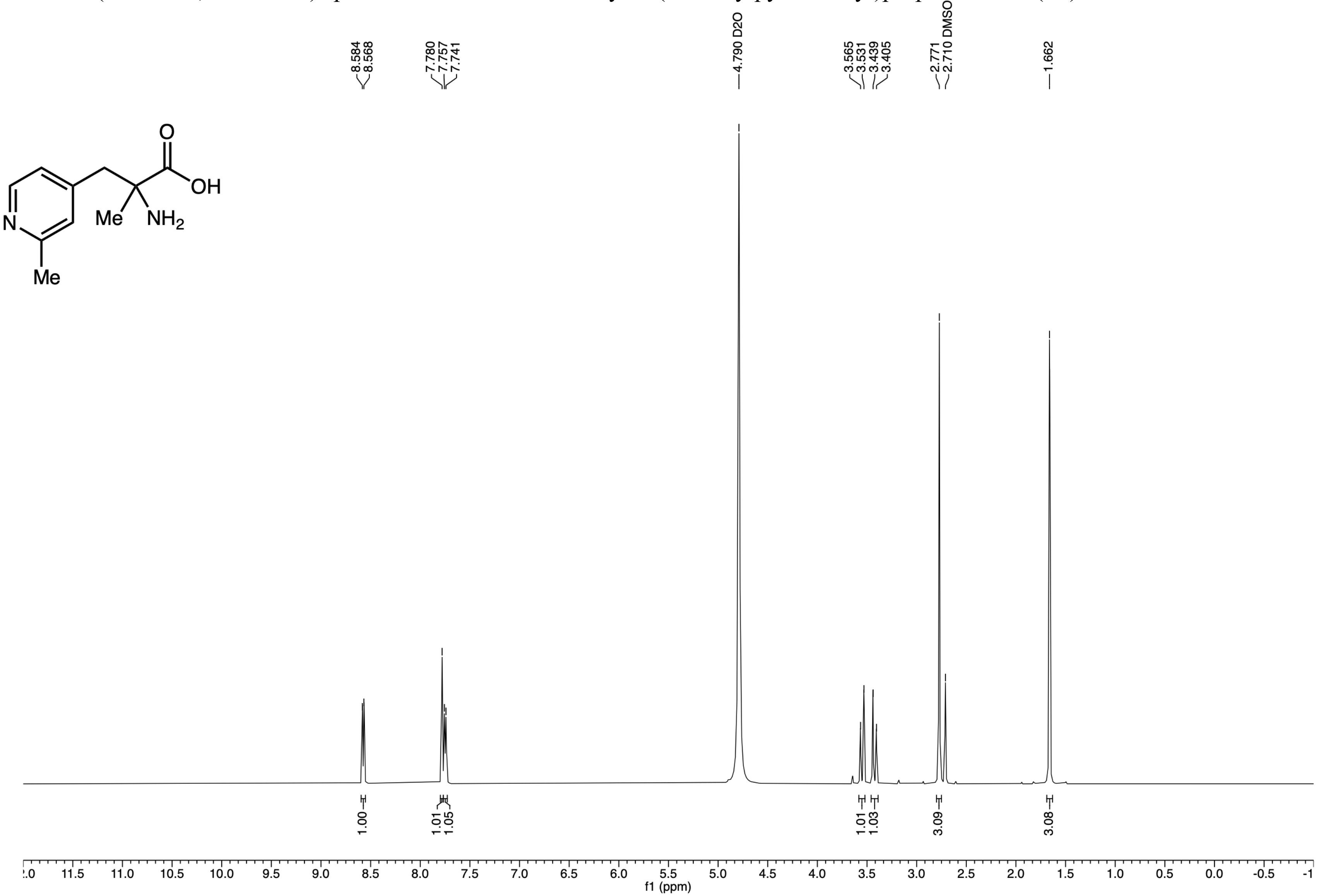

$^{13}C$ NMR (100 MHz, $D_2O$+HCl) spectrum of 2-amino-2-methyl-3-(2-methylpyridin-4-yl)propanoic acid (**3h**)

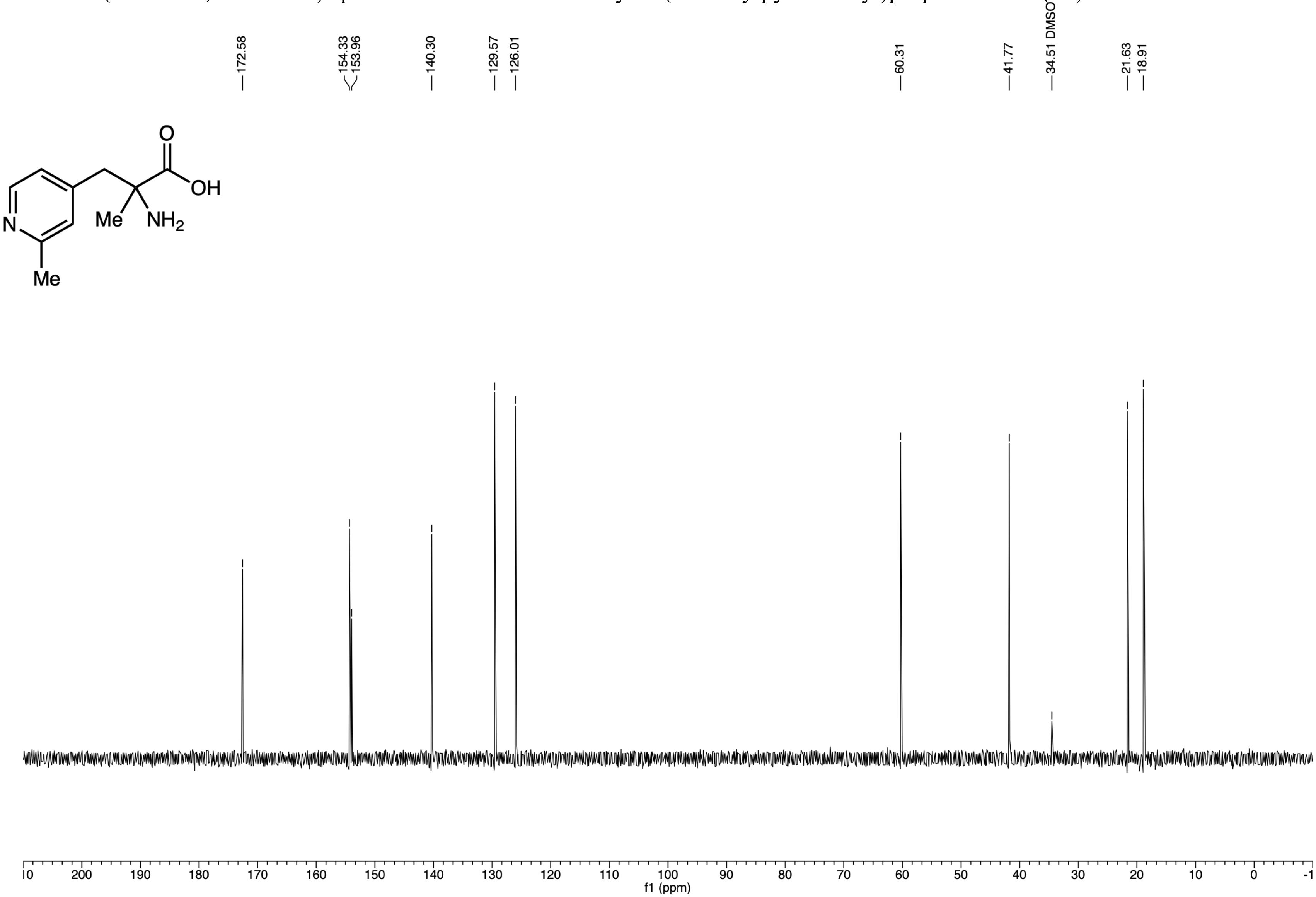

$^1H$ NMR (400 MHz, $D_2O$+HCl) spectrum of 2-amino-2-methyl-3-(3-methylpyridin-4-yl)propanoic acid (**3i**)

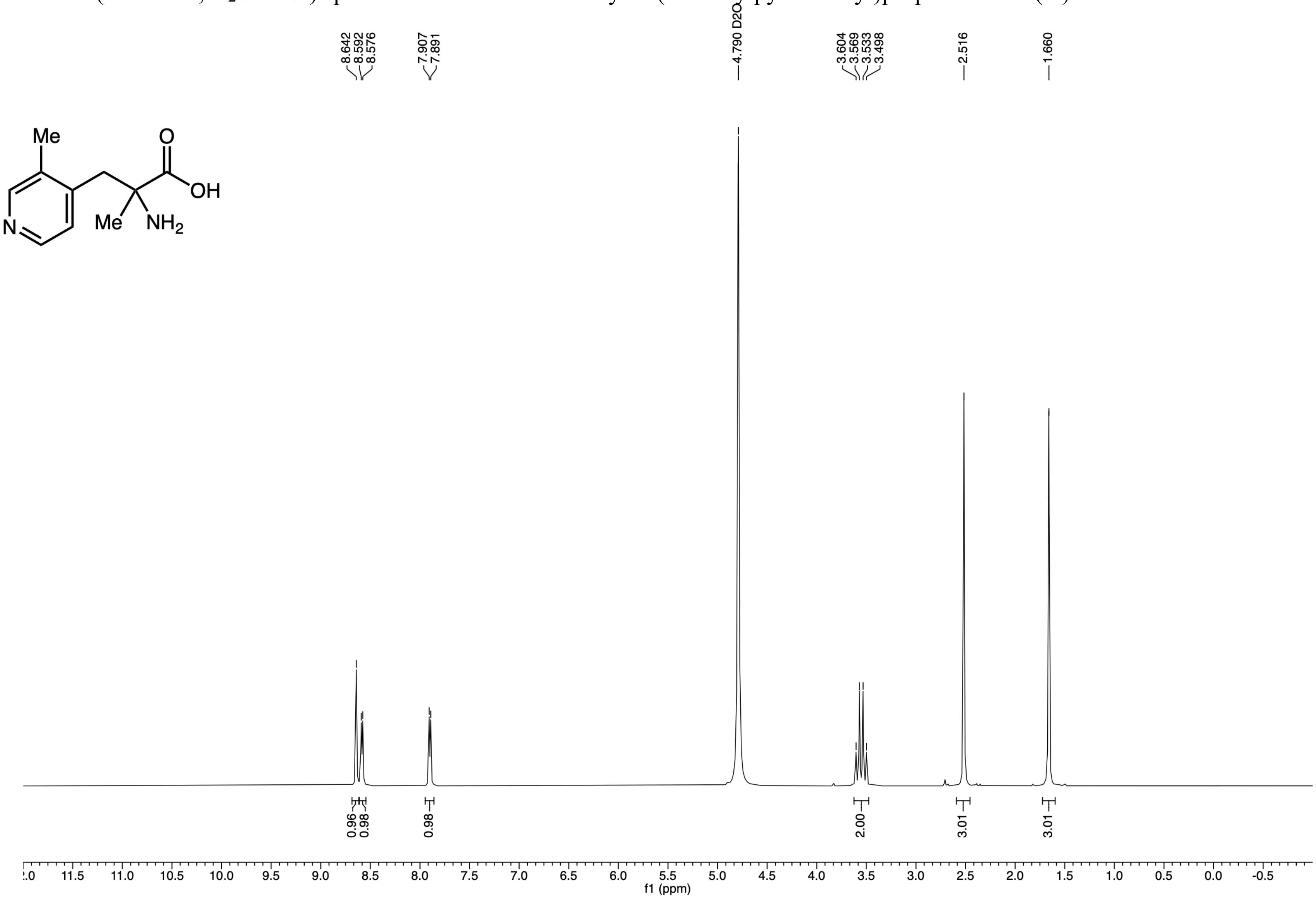

$^{13}C$ NMR (100 MHz, $D_2O$+HCl) spectrum of 2-amino-2-methyl-3-(3-methylpyridin-4-yl)propanoic acid (**3i**)

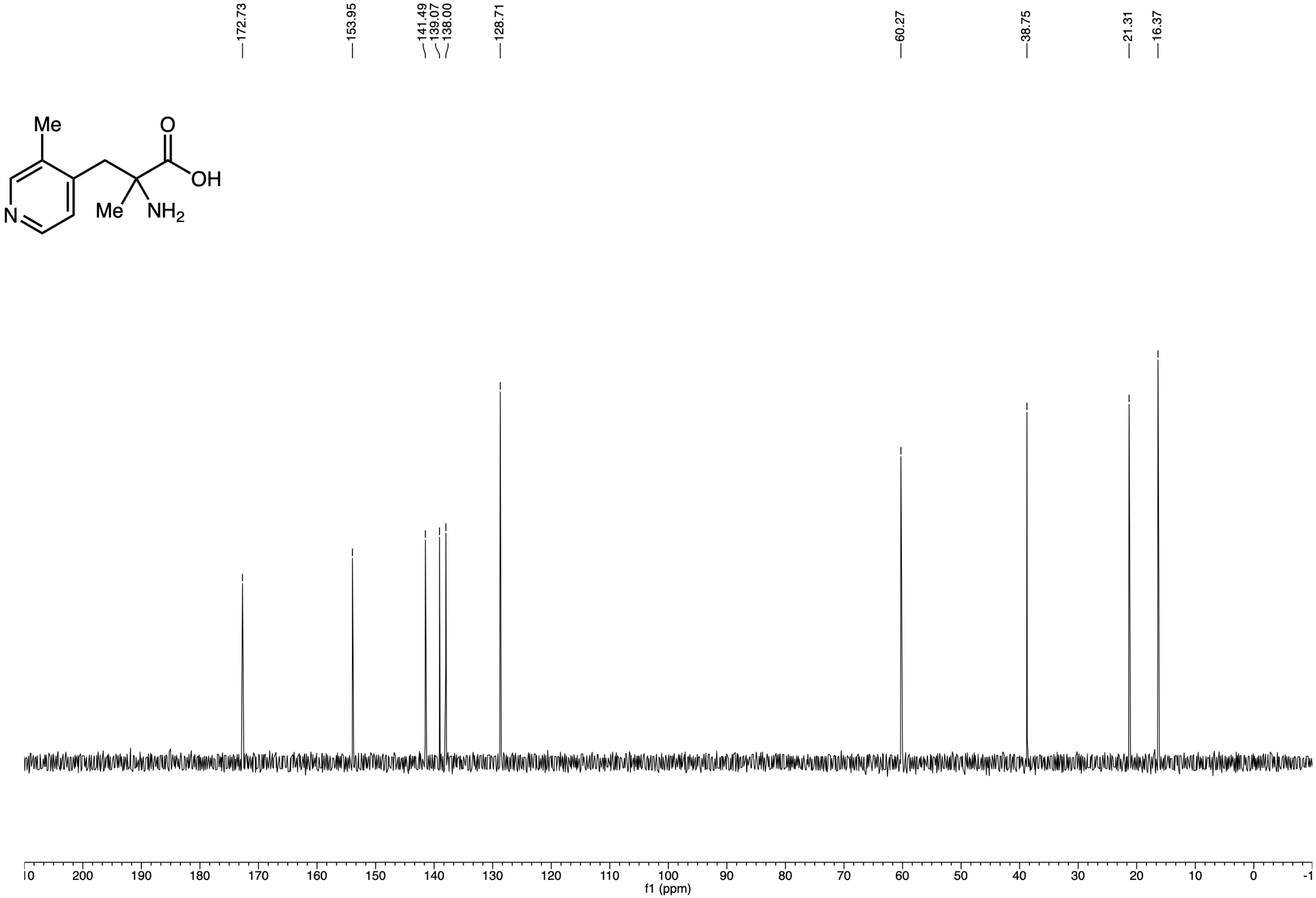

$^1H$ NMR (400 MHz, $D_2O$+HCl) spectrum of 2-amino-3-(3-fluoropyridin-4-yl)-2-methylpropanoic acid (**3j**)

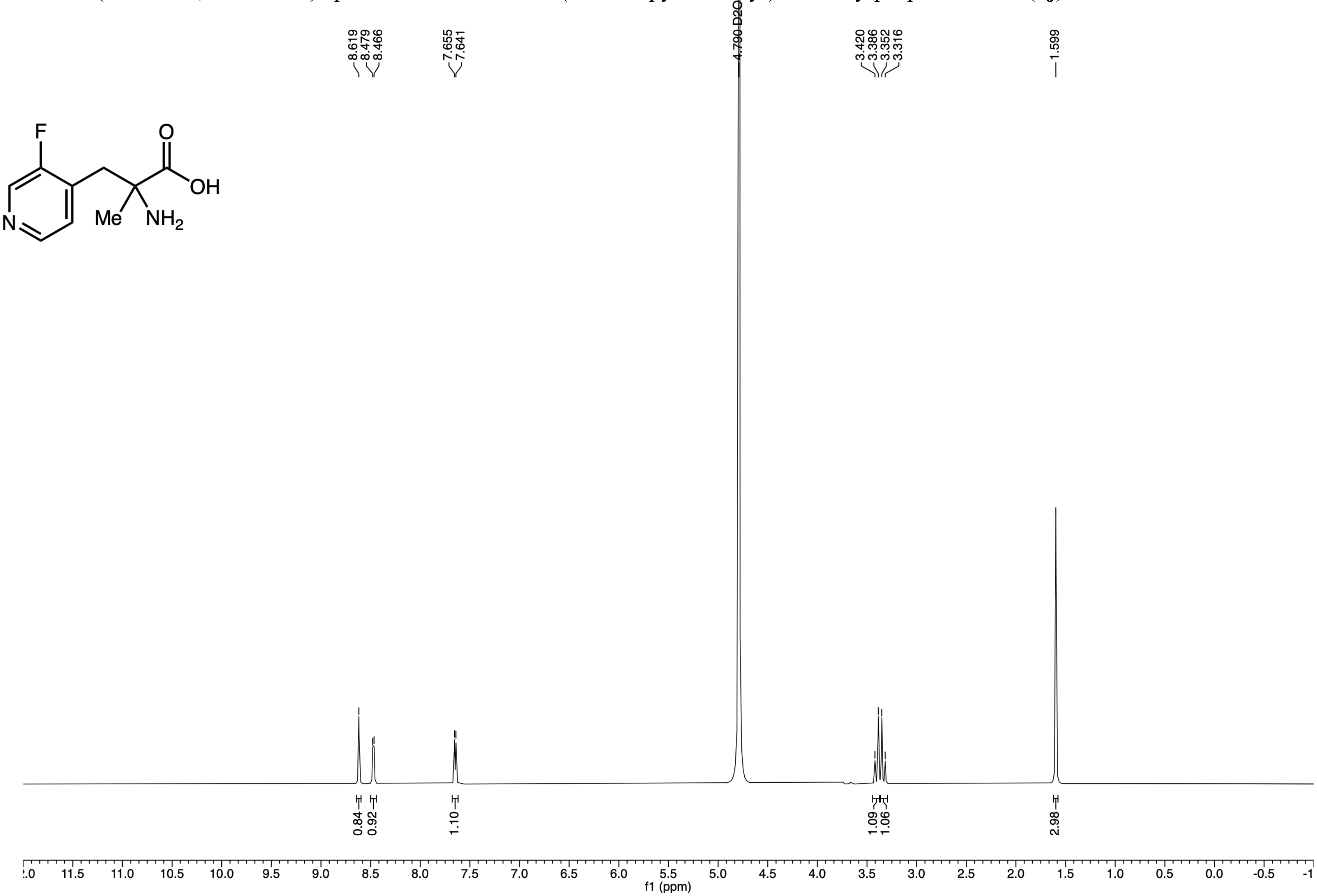

$^{13}C$ NMR (100 MHz, $D_2O$+HCl) spectrum of 2-amino-3-(3-fluoropyridin-4-yl)-2-methylpropanoic acid (**3j**)

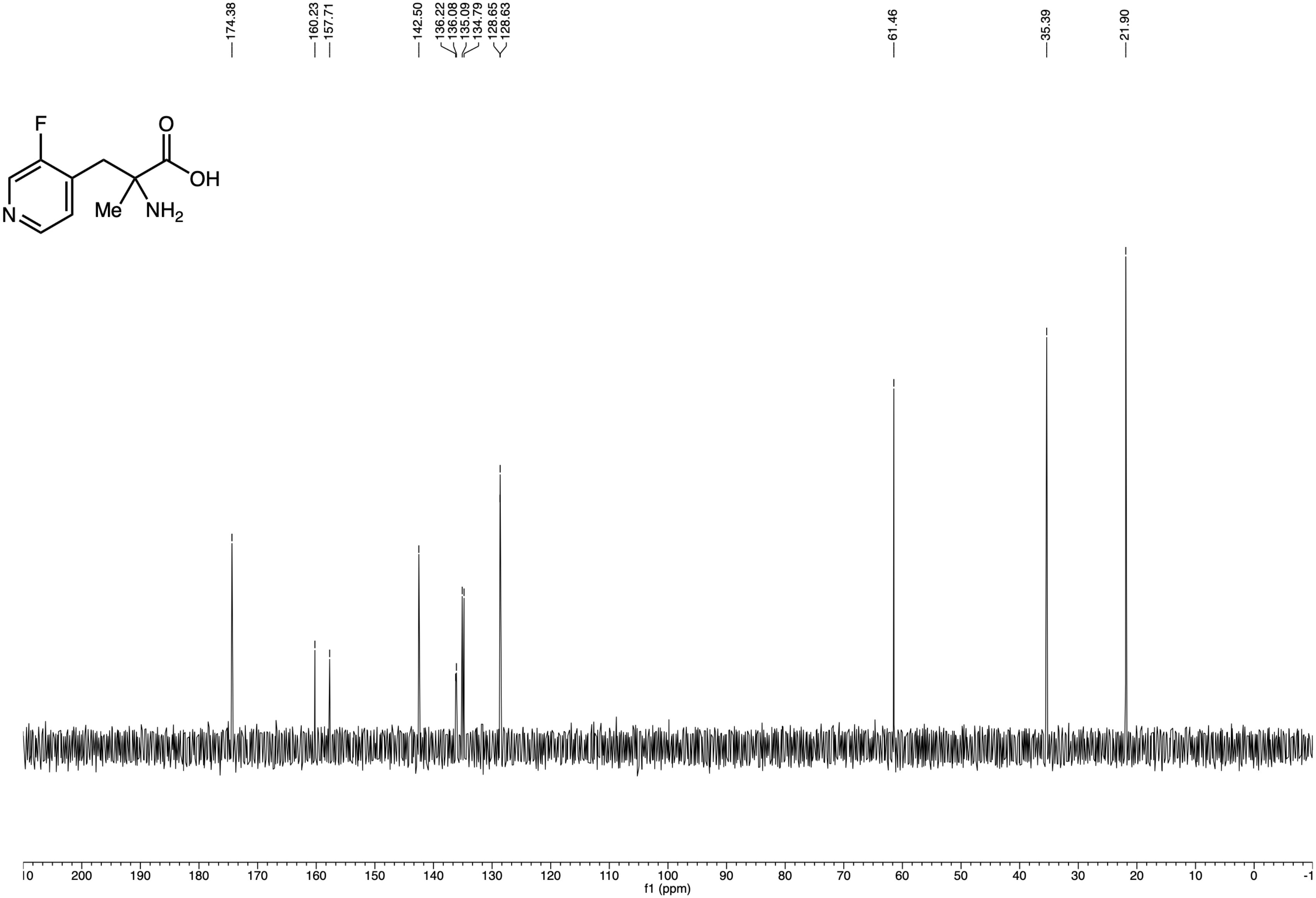

$^{19}F$ NMR (376 MHz, $D_2O$+HCl) spectrum of 2-amino-3-(3-fluoropyridin-4-yl)-2-methylpropanoic acid (**3j**)

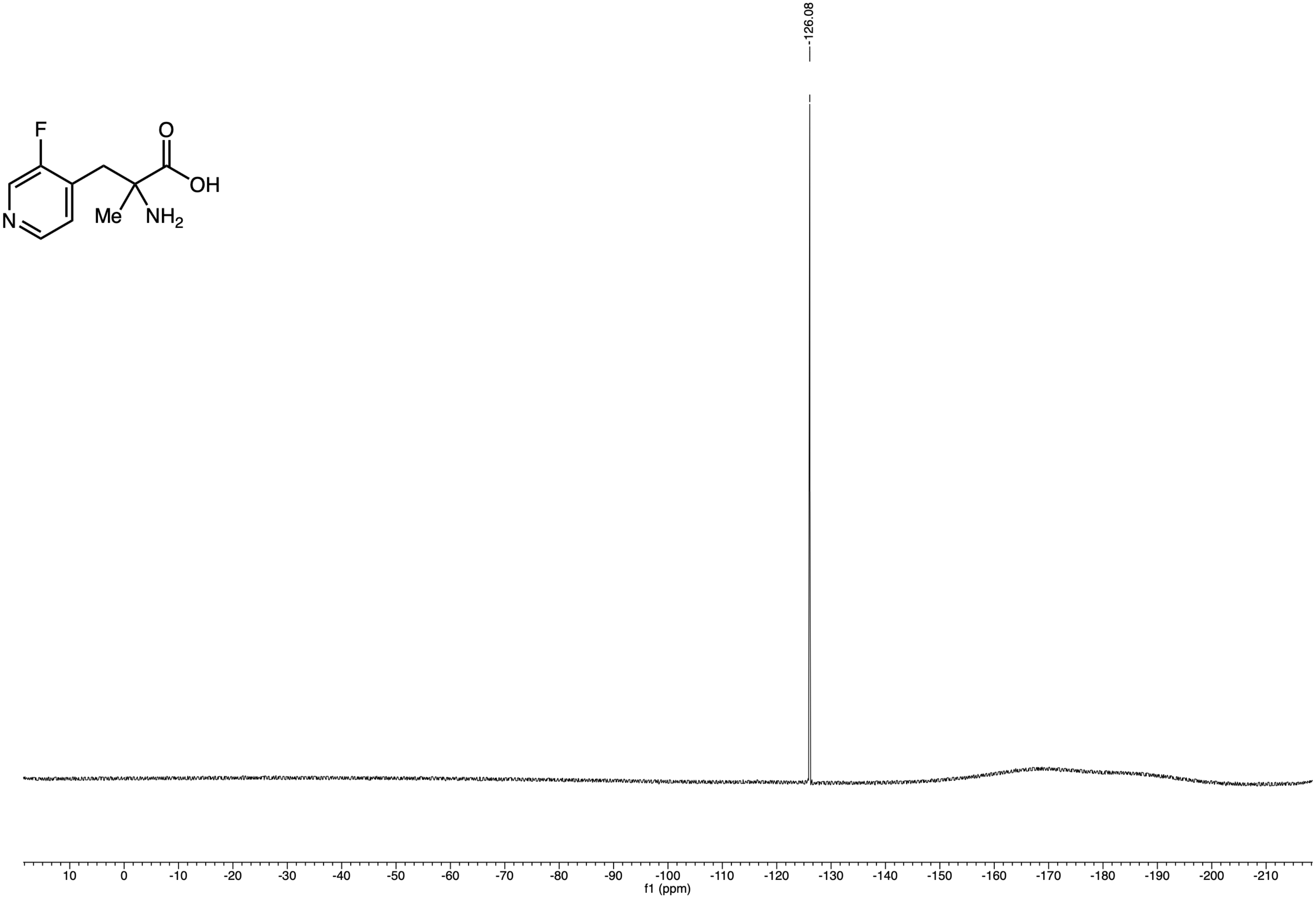

$^1H$ NMR (400 MHz, $D_2O$+HCl) spectrum of 2-amino-2-methyl-3-(2-(trifluoromethyl)pyridin-4-yl)propanoic acid (**3k**)

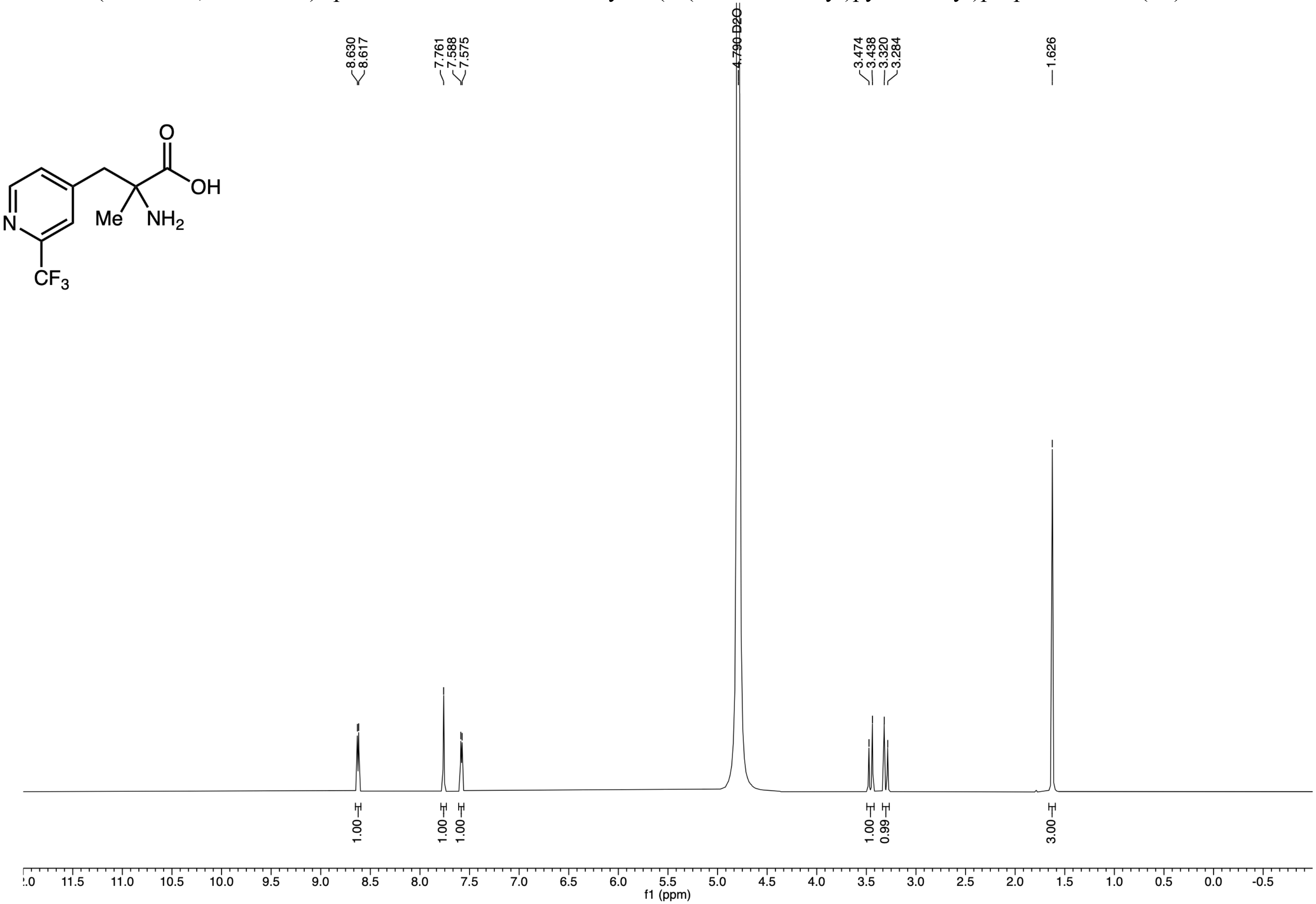

$^{13}C$ NMR (100 MHz, $D_2O$+HCl) spectrum of 2-amino-2-methyl-3-(2-(trifluoromethyl)pyridin-4-yl)propanoic acid (**3k**)

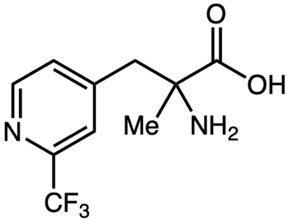


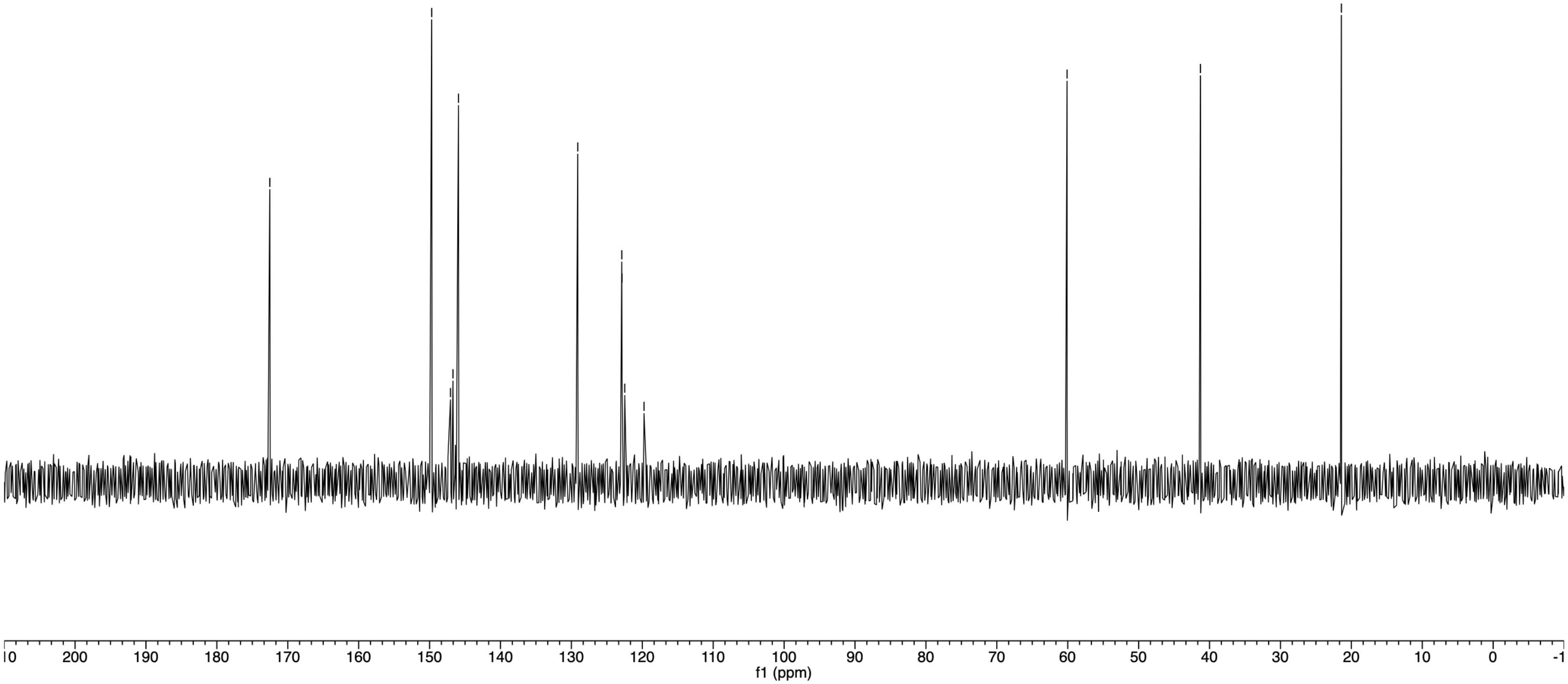

$^{19}F$ NMR (400 MHz, $D_2O$+HCl) spectrum of 2-amino-2-methyl-3-(2-(trifluoromethyl)pyridin-4-yl)propanoic acid (**3k**)

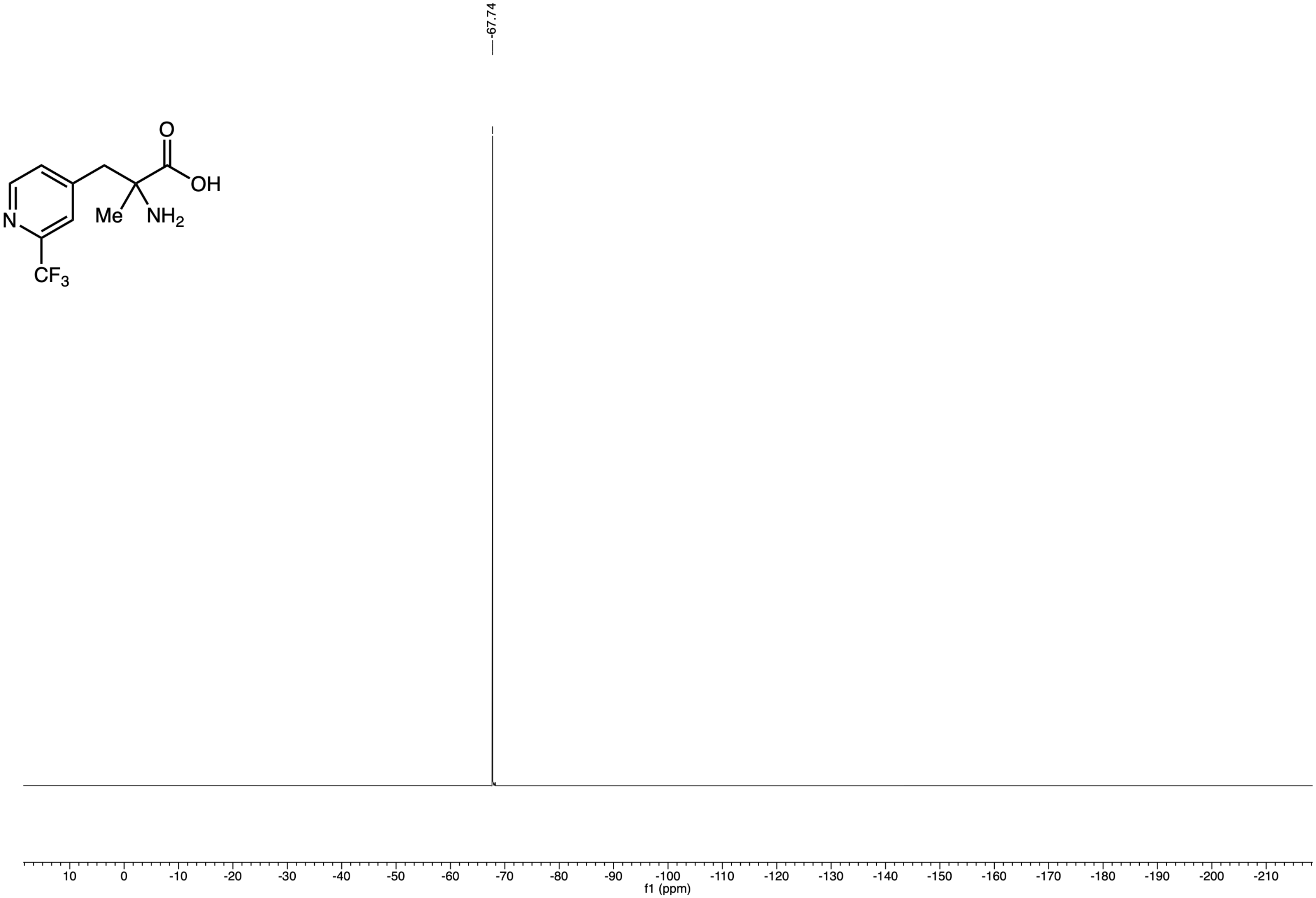

### $^1H$ NMR (400 MHz, $D_2O$+HCl) spectrum of 2-amino-2-methyl-3-(pyridin-2-yl)propanoic acid (**3l**)

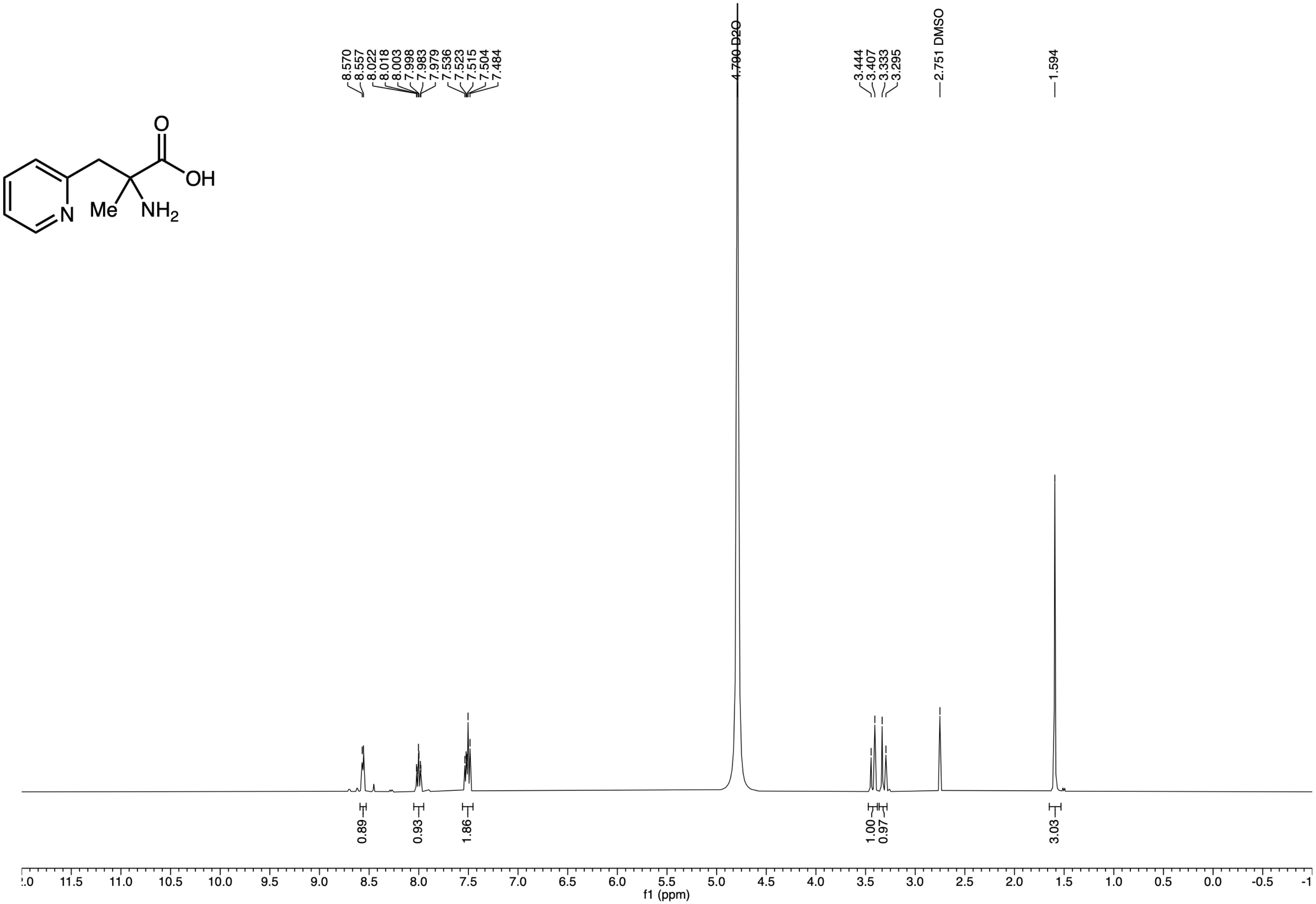

$^{13}C$ NMR (100 MHz, $D_2O$+HCl) spectrum of 2-amino-2-methyl-3-(pyridin-2-yl)propanoic acid (**3l**)

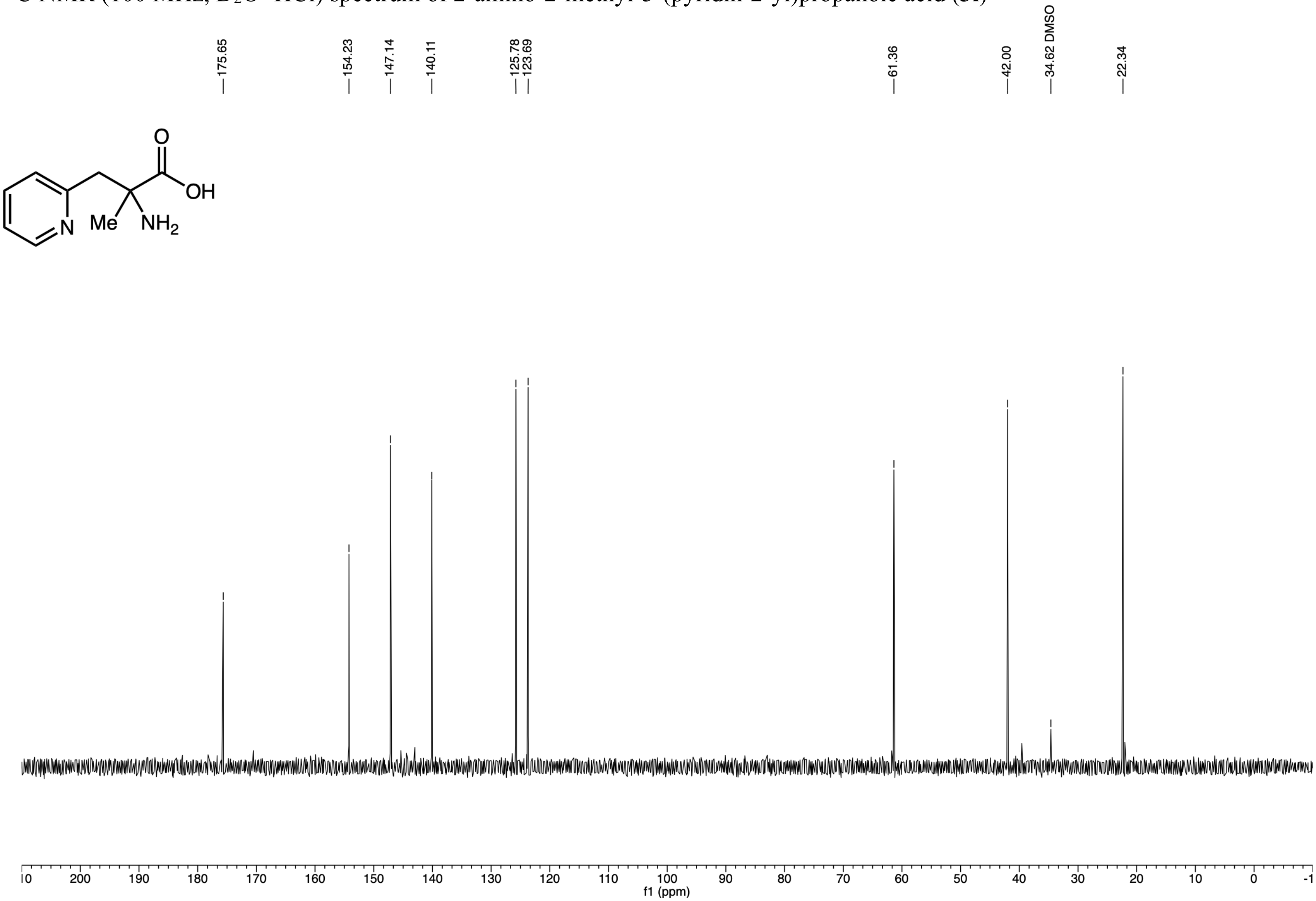

$^1H$ NMR (500 MHz, $D_2O$+HCl) spectrum of 2-amino-2-methyl-3-(pyrimidin-5-yl)propanoic acid (**3m**)

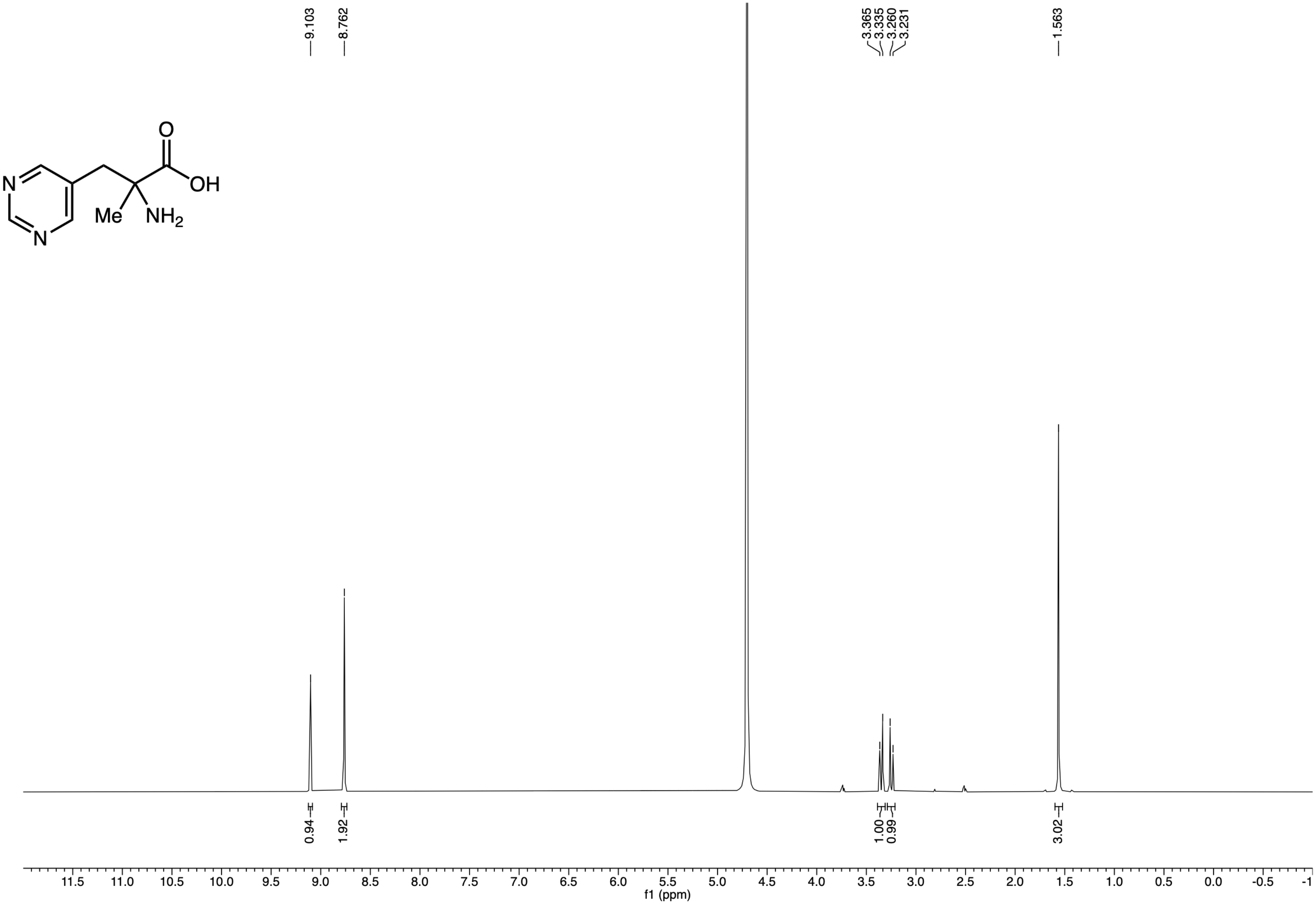

$^{13}C$ NMR (126 MHz, $D_2O$+HCl) spectrum of 2-amino-2-methyl-3-(pyrimidin-5-yl)propanoic acid (**3m**)

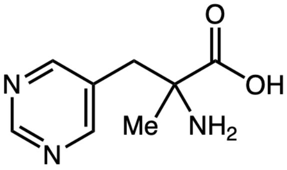


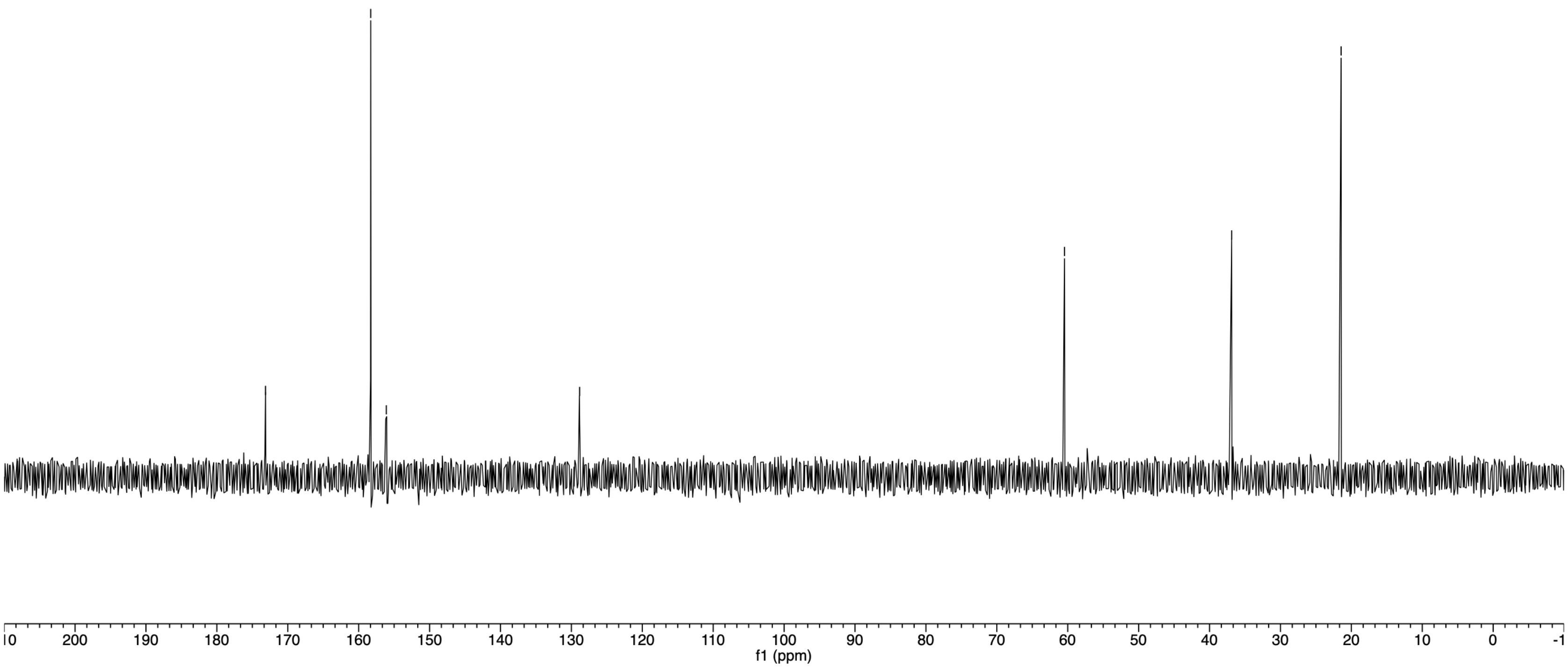

$^1H$ NMR (400 MHz, $D_2O$+HCl) spectrum of 2-amino-2-methyl-3-(pyrazin-2-yl)propanoic acid (**3n**)

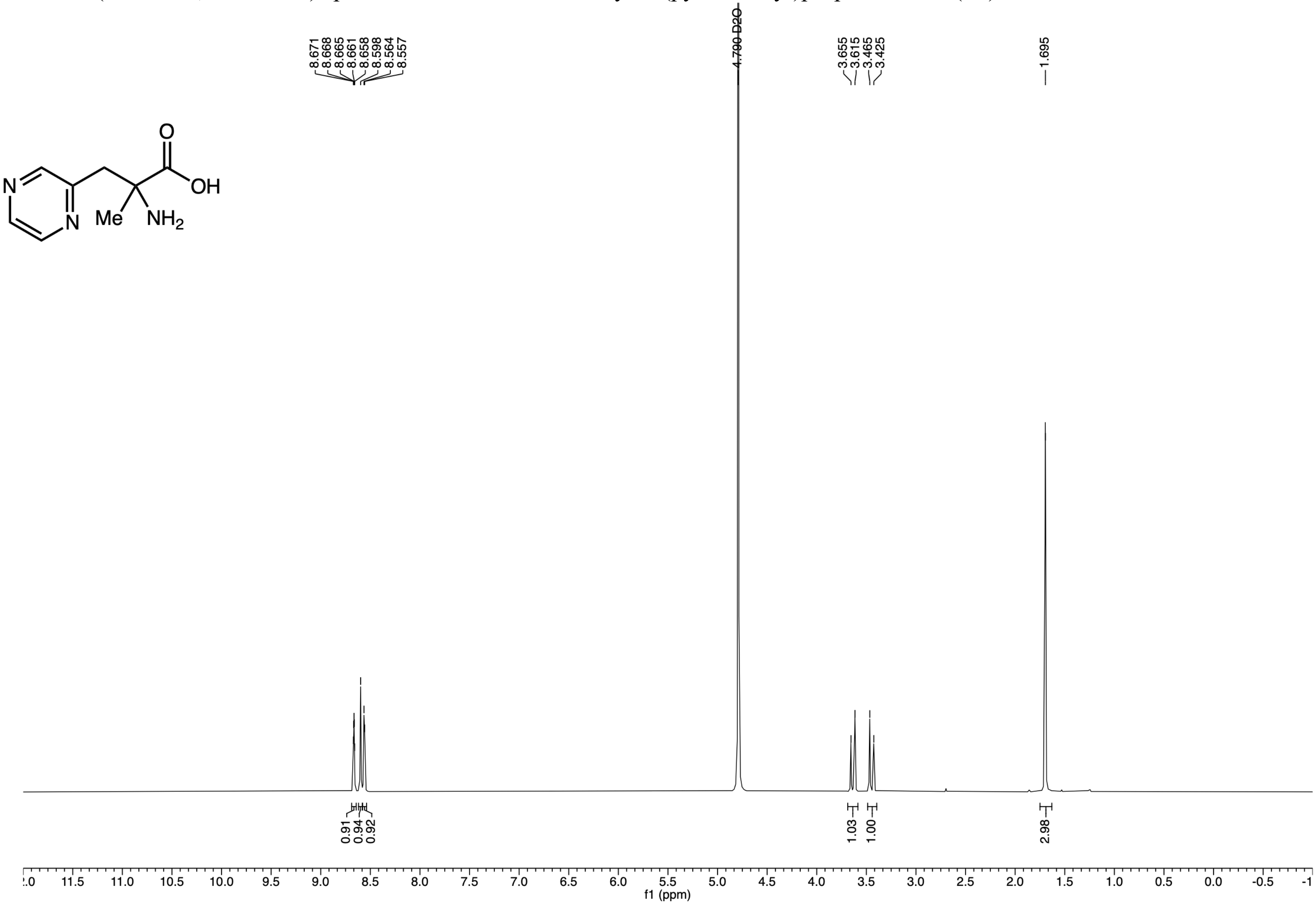

$^{13}C$ NMR (100 MHz, $D_2O$+HCl) spectrum of 2-amino-2-methyl-3-(pyrazin-2-yl)propanoic acid (**3n**)

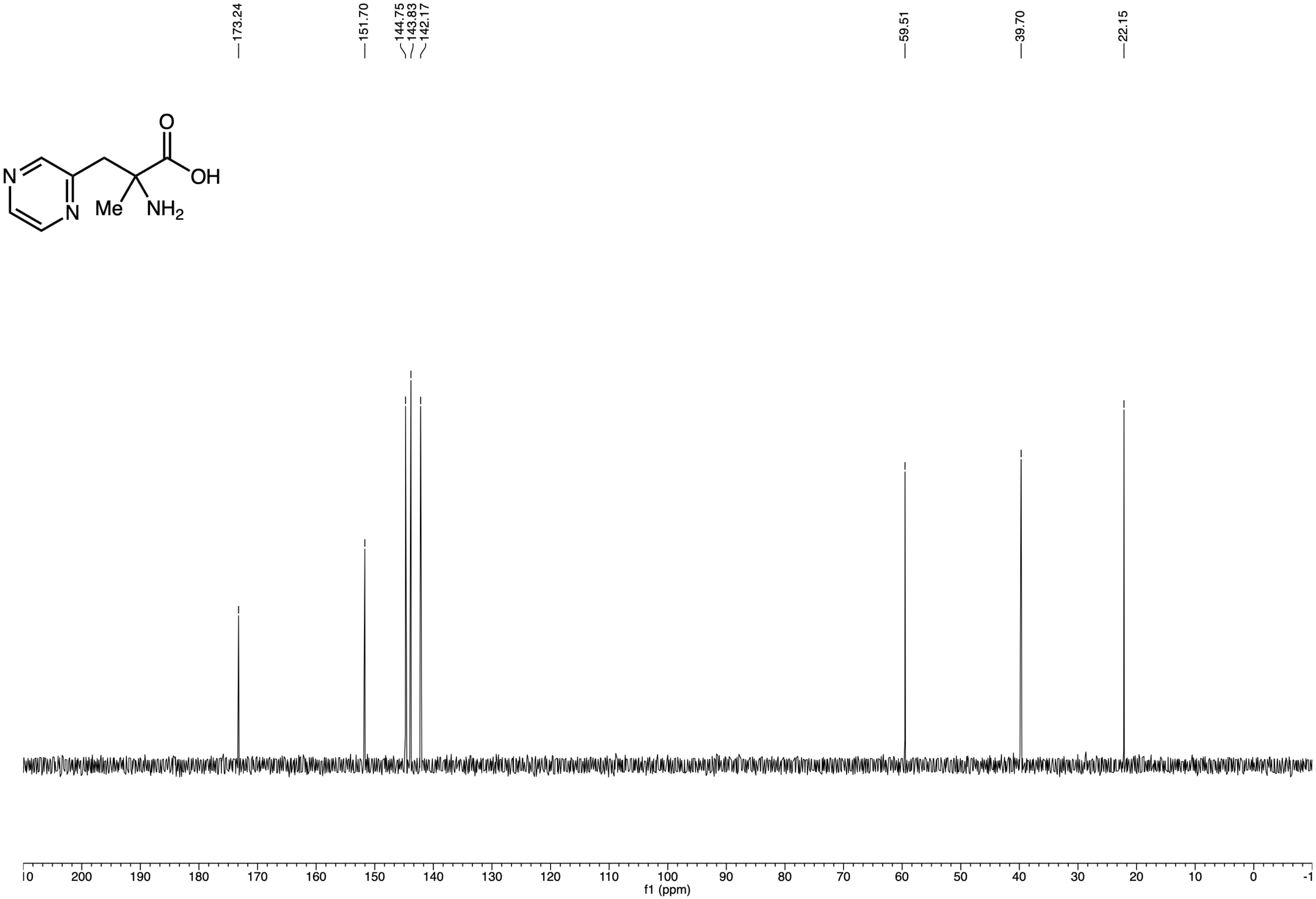

$^1H$ NMR (400 MHz, $D_2O$+HCl) spectrum of 2-amino-2-methyl-3-(quinolin-6-yl)propanoic acid (**3o**)

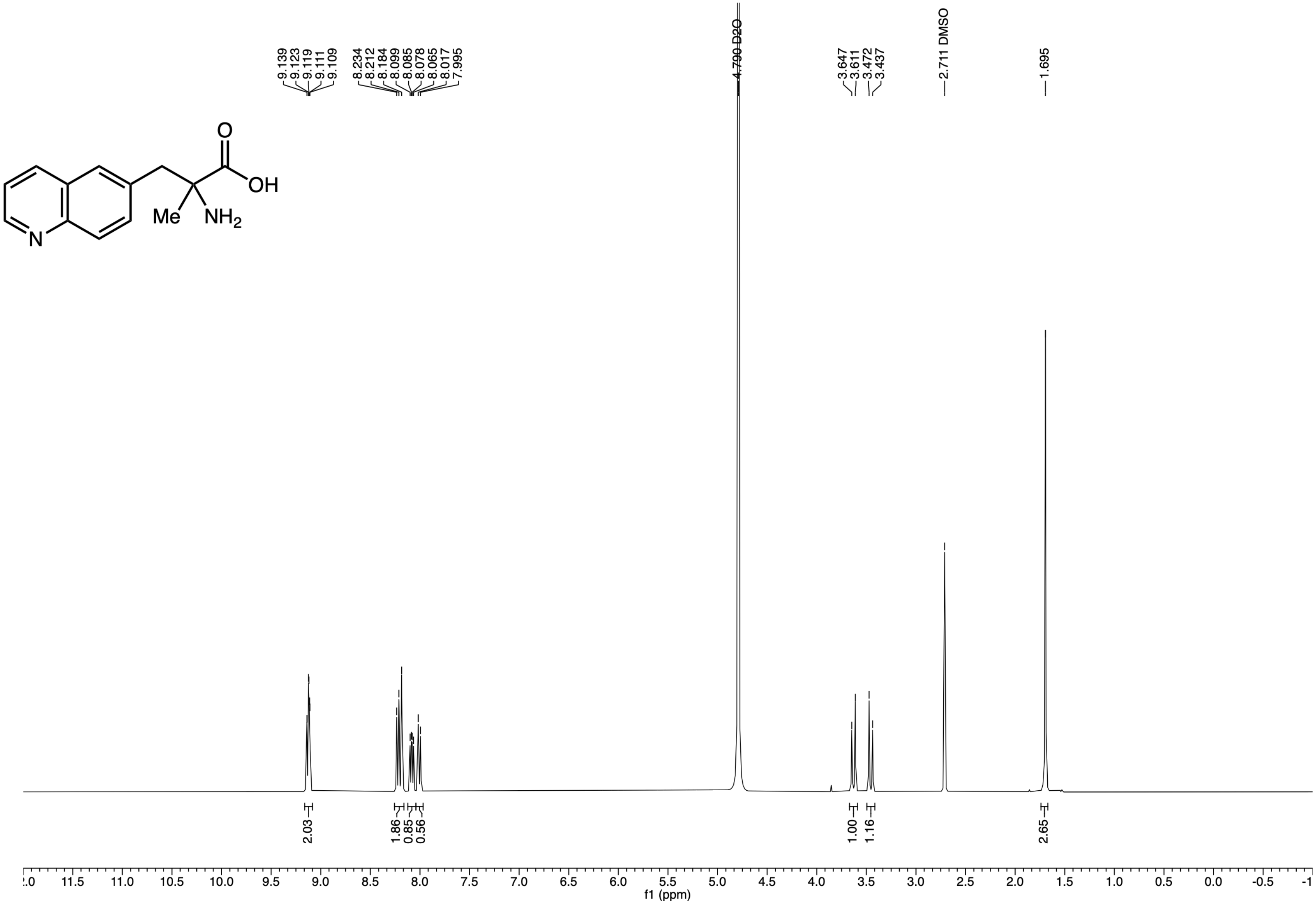

$^{13}C$ NMR (100 MHz, $D_2O$+HCl) spectrum of 2-amino-2-methyl-3-(quinolin-6-yl)propanoic acid (**3o**)

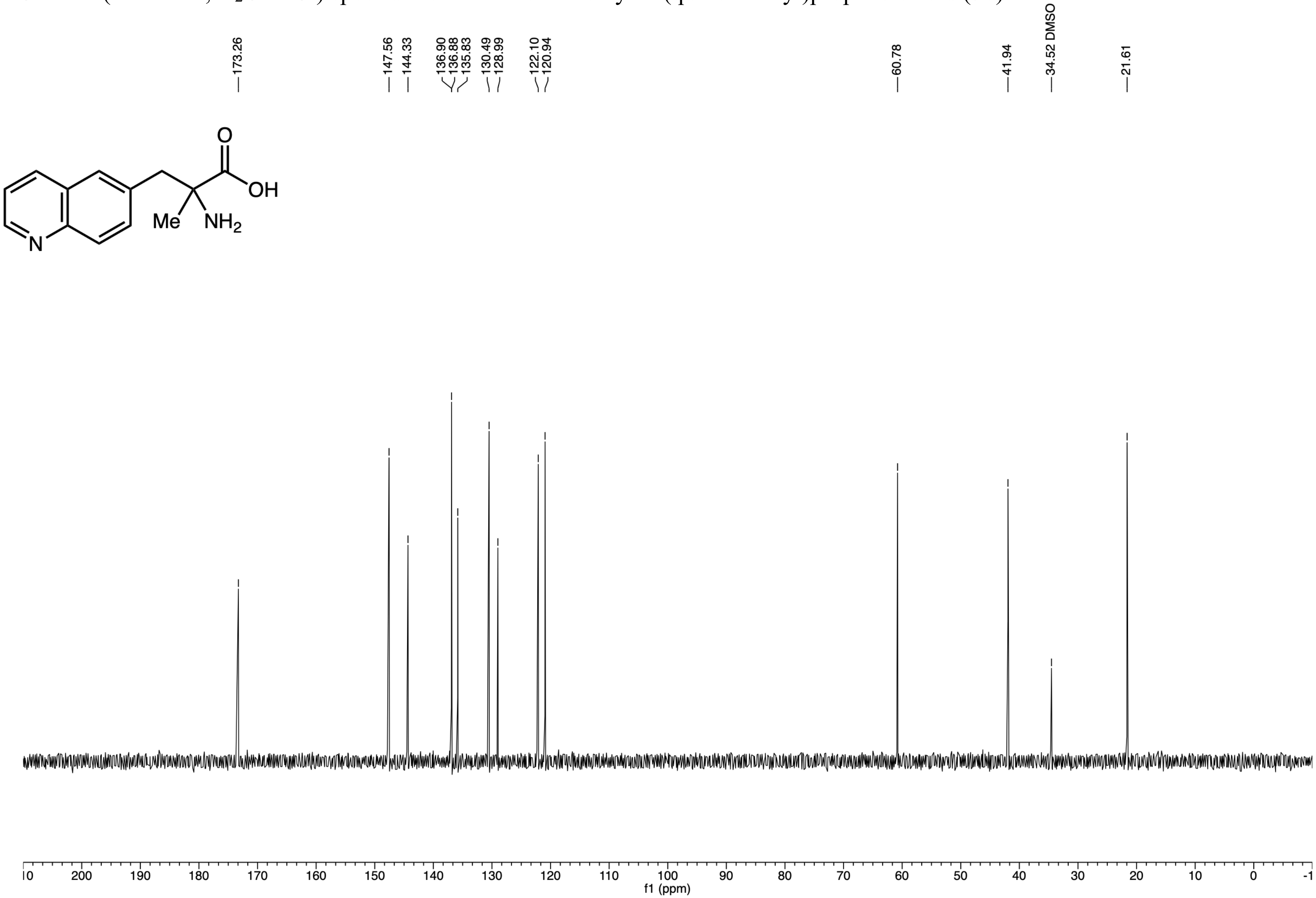

$^1H$ NMR (500 MHz, $D_2O$+HCl) spectrum of 2-amino-3-(5,6-dimethoxypyridin-3-yl)-2-methylpropanoic acid (**3p**)

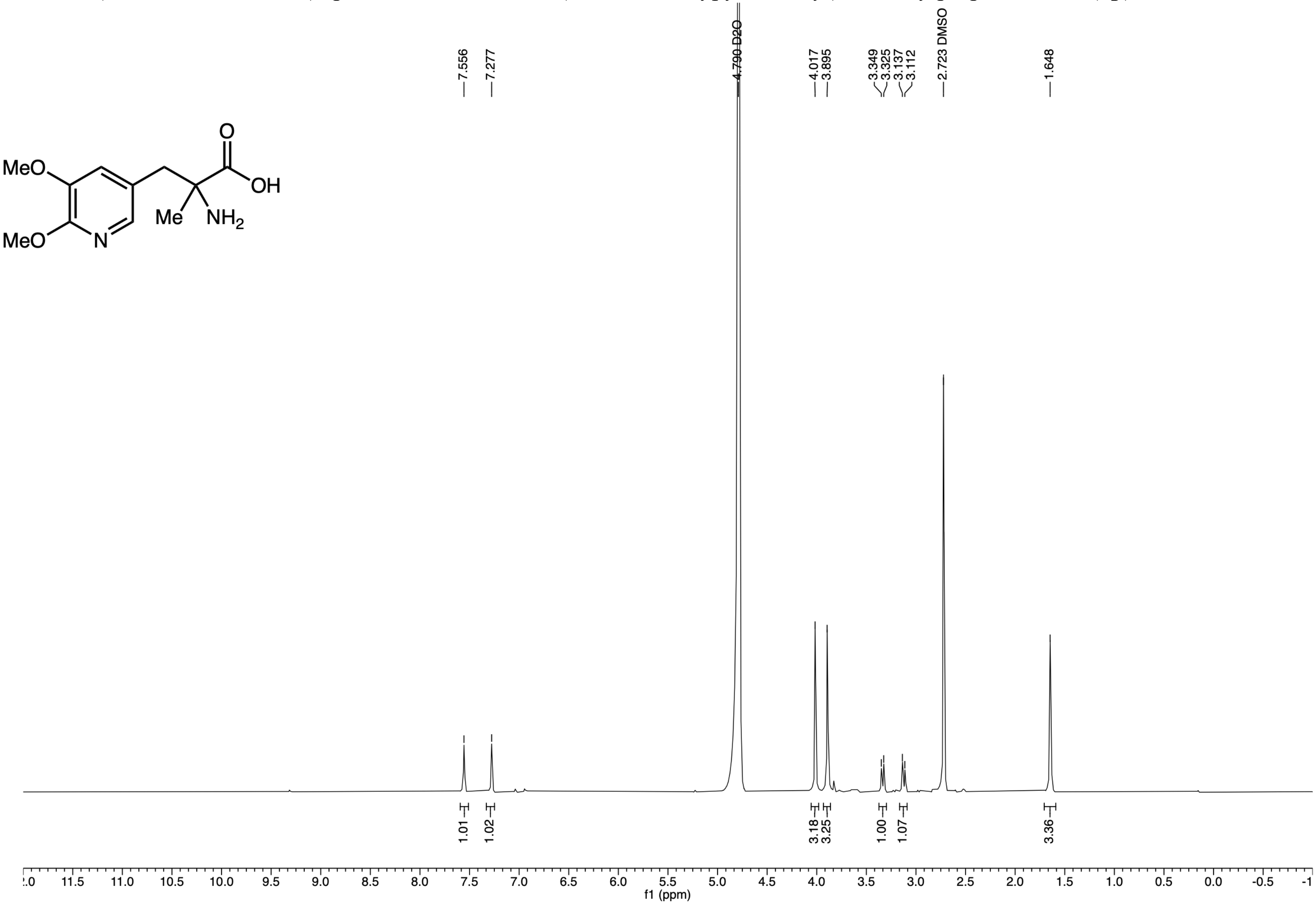

$^{13}C$ NMR (126 MHz, $D_2O$+HCl) spectrum of 2-amino-3-(5,6-dimethoxypyridin-3-yl)-2-methylpropanoic acid (**3p**)

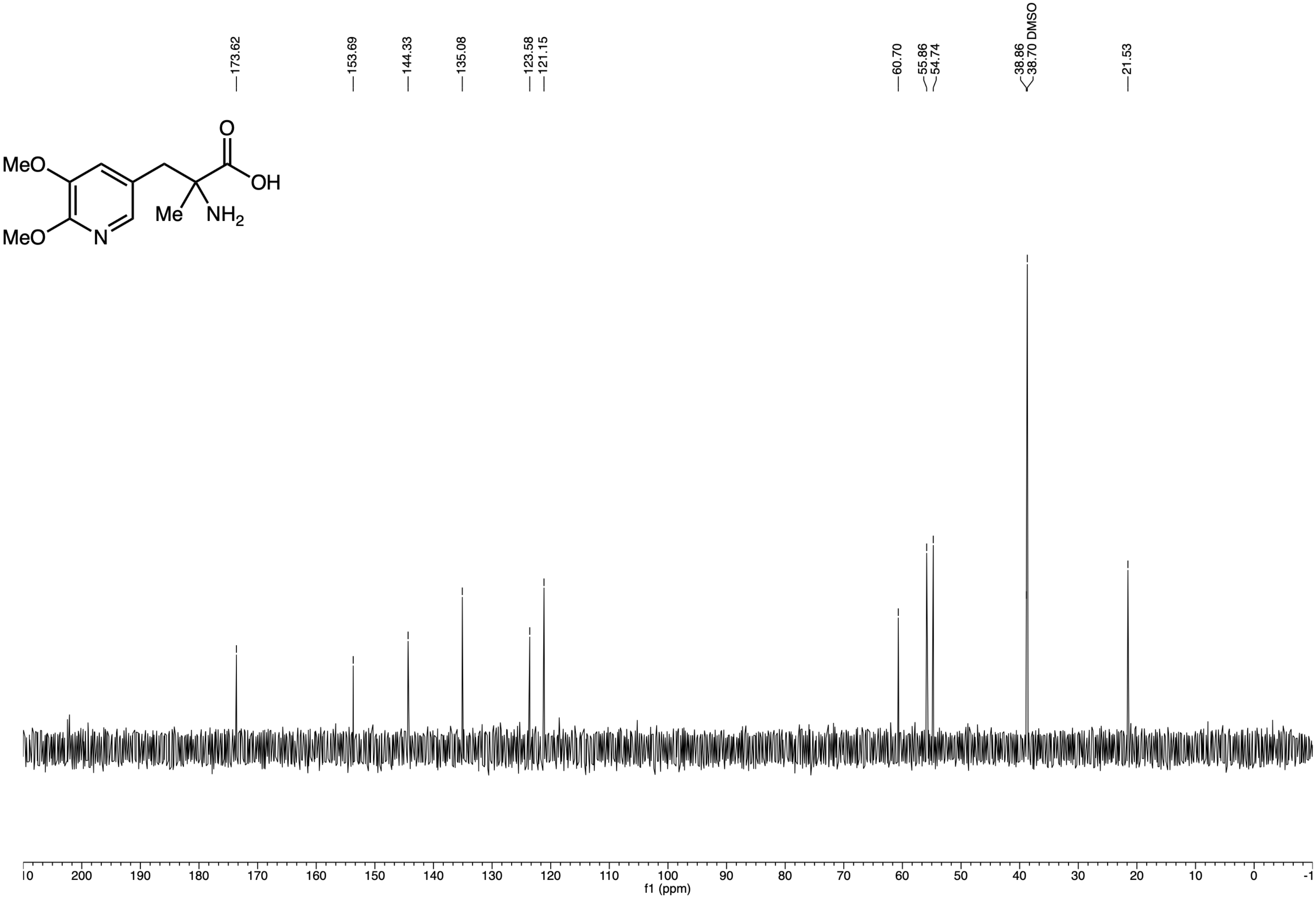

### $^1H$ NMR (500 MHz, $D_2O$+HCl) spectrum of 3-([2,2'-bipyridin]-5-yl)-2-amino-2-methylpropanoic acid (**3q**)

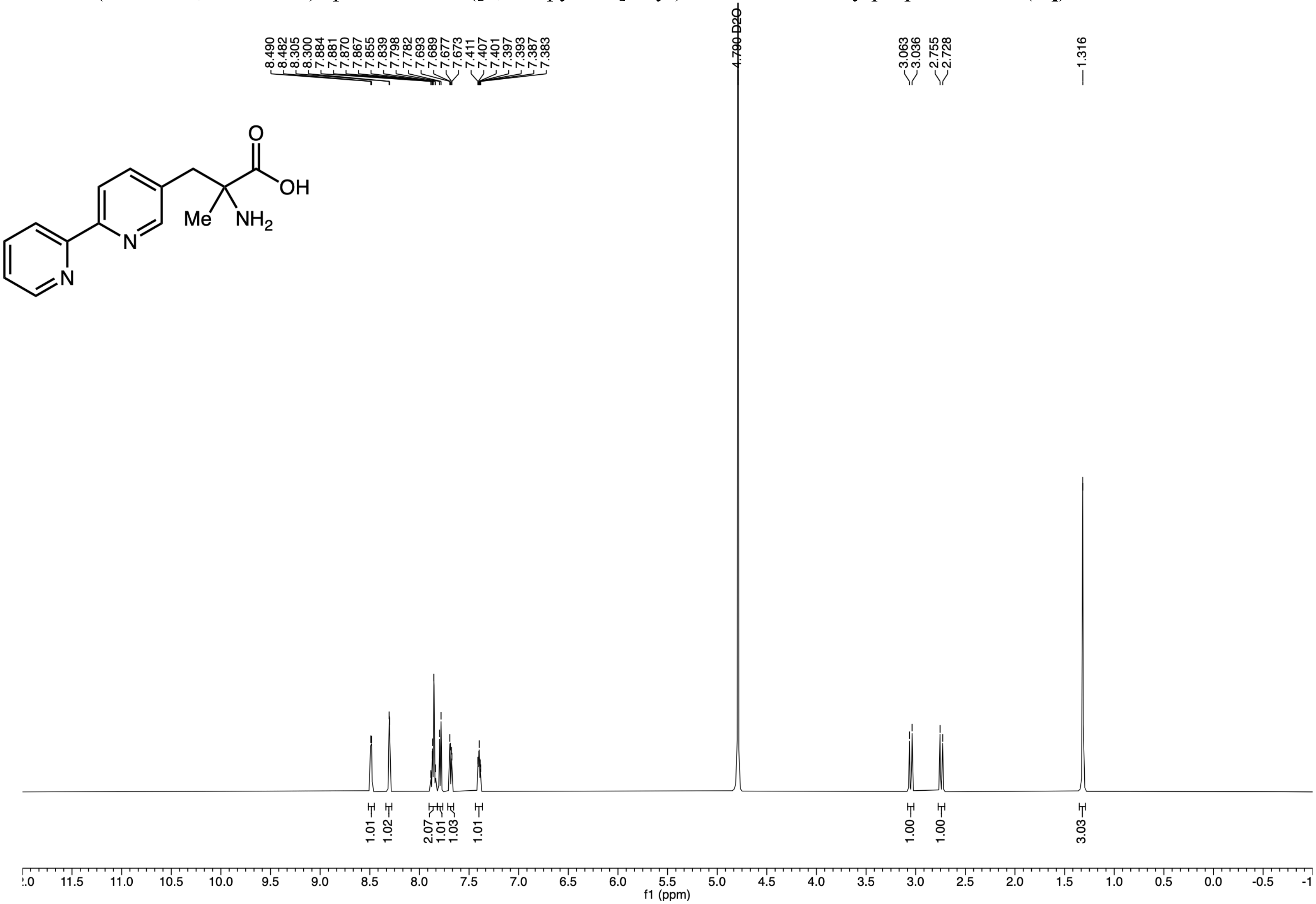

$^{13}C$ NMR (126 MHz, $D_2O$+HCl) spectrum of 3-([2,2'-bipyridin]-5-yl)-2-amino-2-methylpropanoic acid (**3q**)

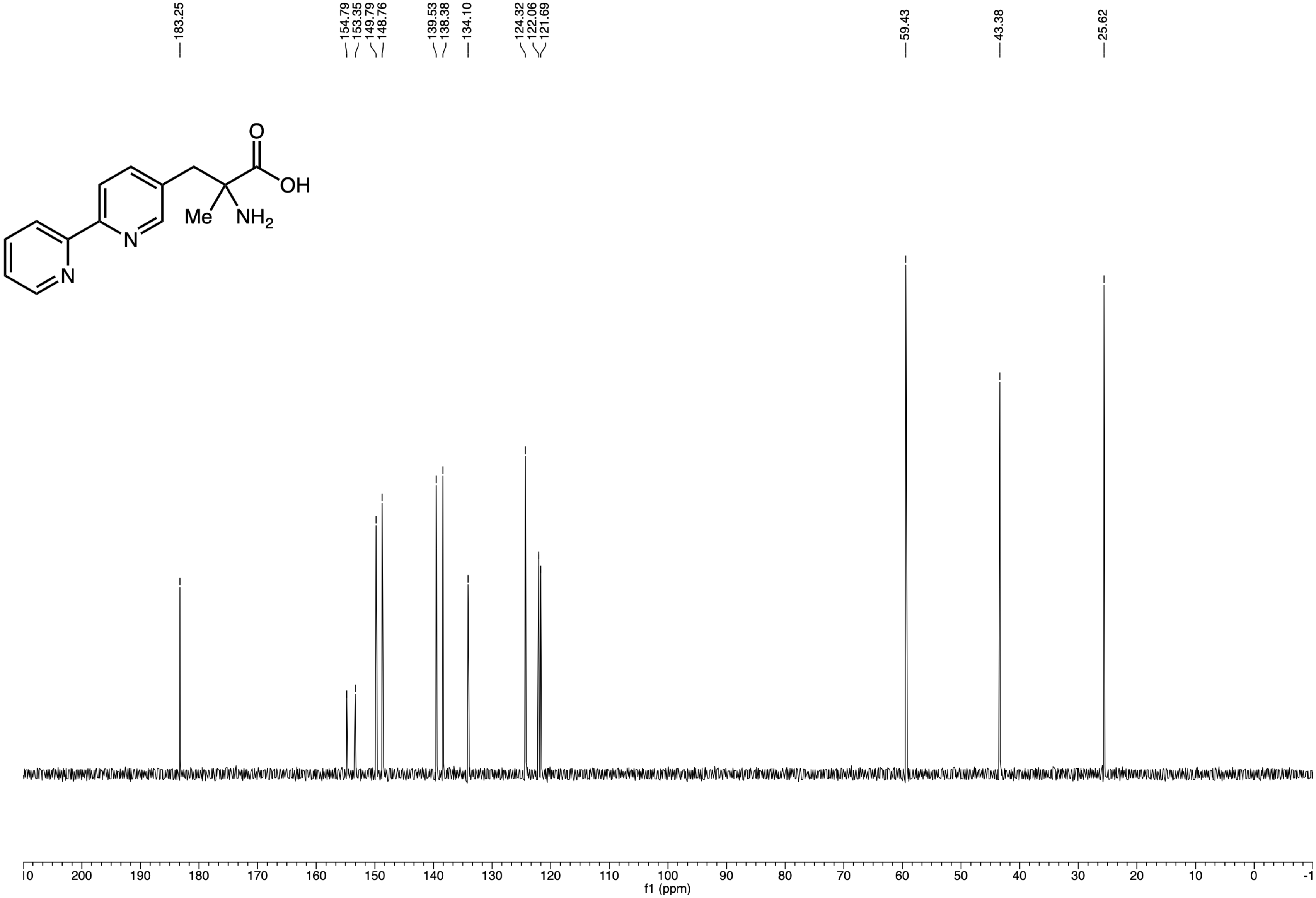

$^1H$ NMR (400 MHz, $D_2O$+HCl) spectrum of 2-amino-2-methyl-3-(thiazol-2-yl)propanoic acid (**3r**)

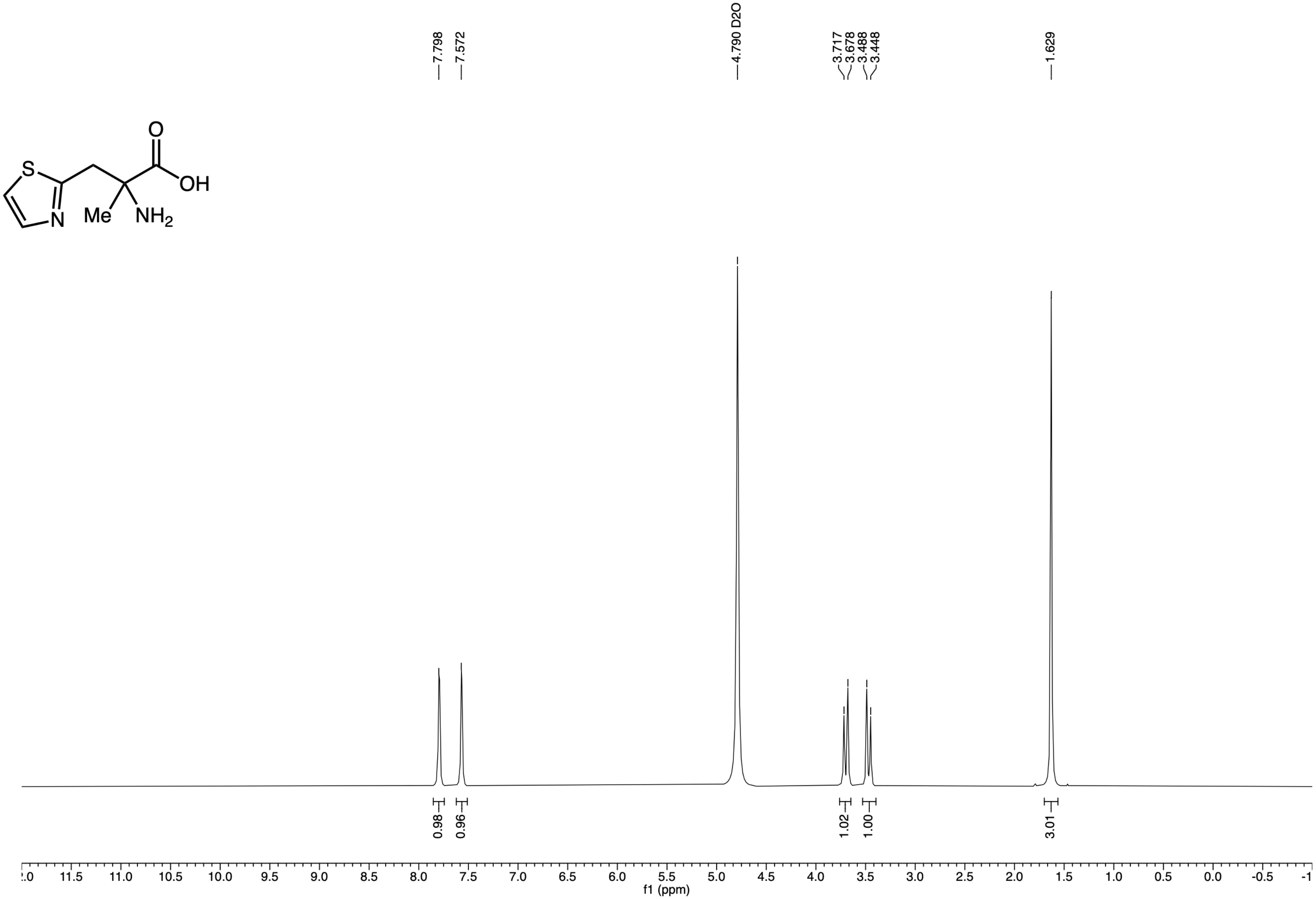

$^{13}C$ NMR (100 MHz, $D_2O$+HCl) spectrum of 2-amino-2-methyl-3-(thiazol-2-yl)propanoic acid (**3r**)

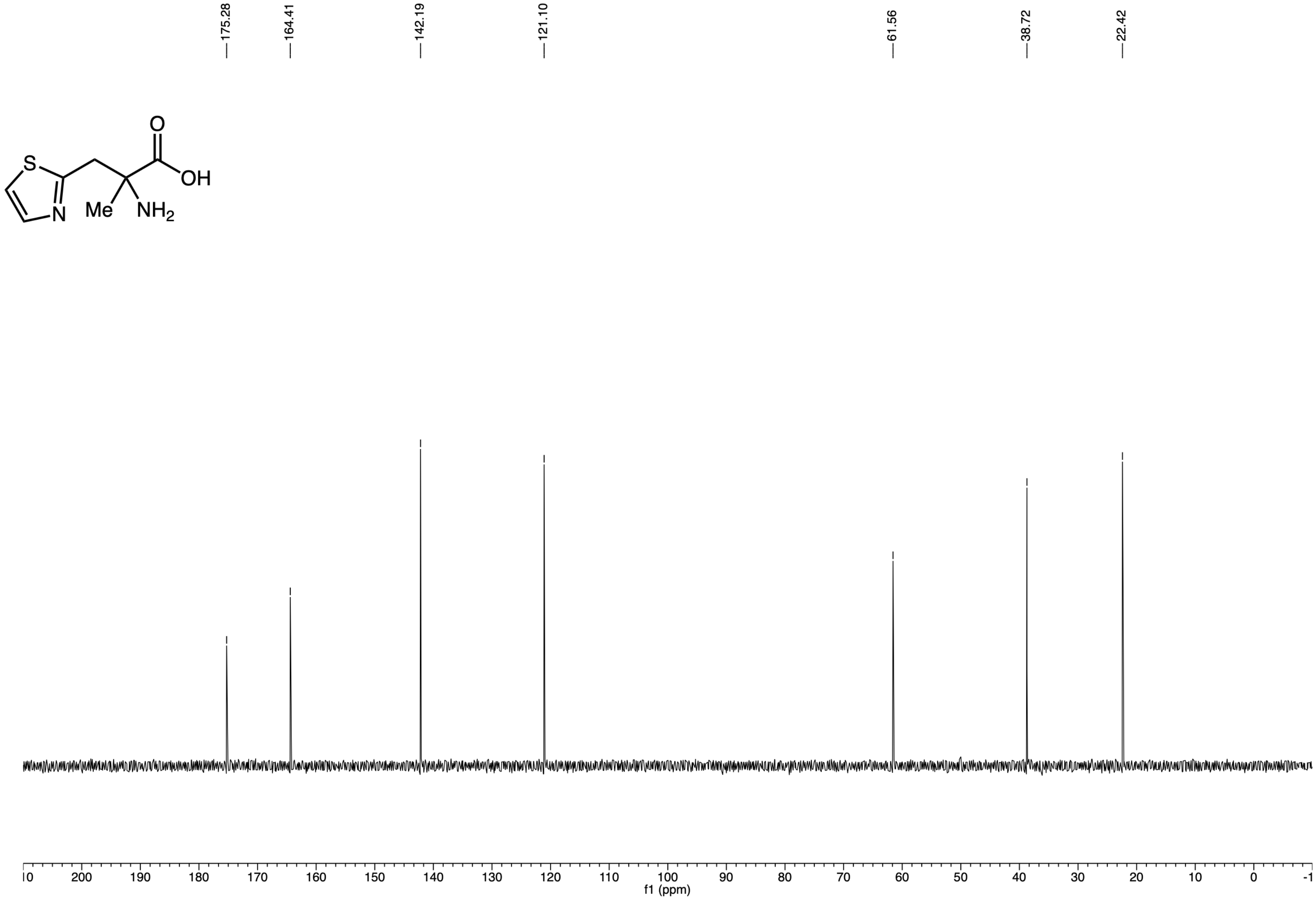

$^1H$ NMR (400 MHz, $D_2O$+HCl) spectrum of 2-amino-2-methyl-3-(oxazol-2-yl)propanoic acid (**3s**)

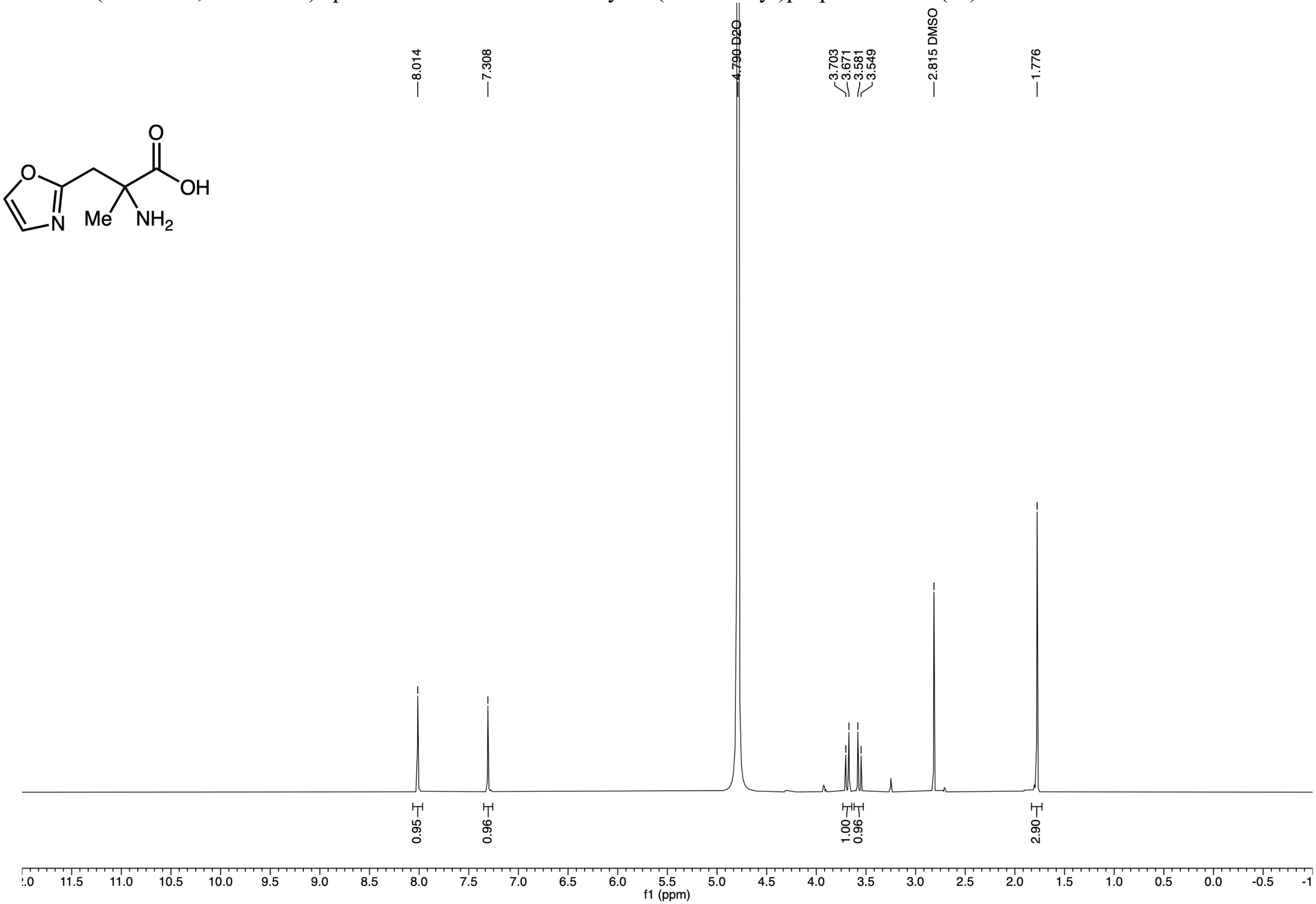

$^{13}C$ NMR (100 MHz, $D_2O$+HCl) spectrum of 2-amino-2-methyl-3-(oxazol-2-yl)propanoic acid (**3s**)

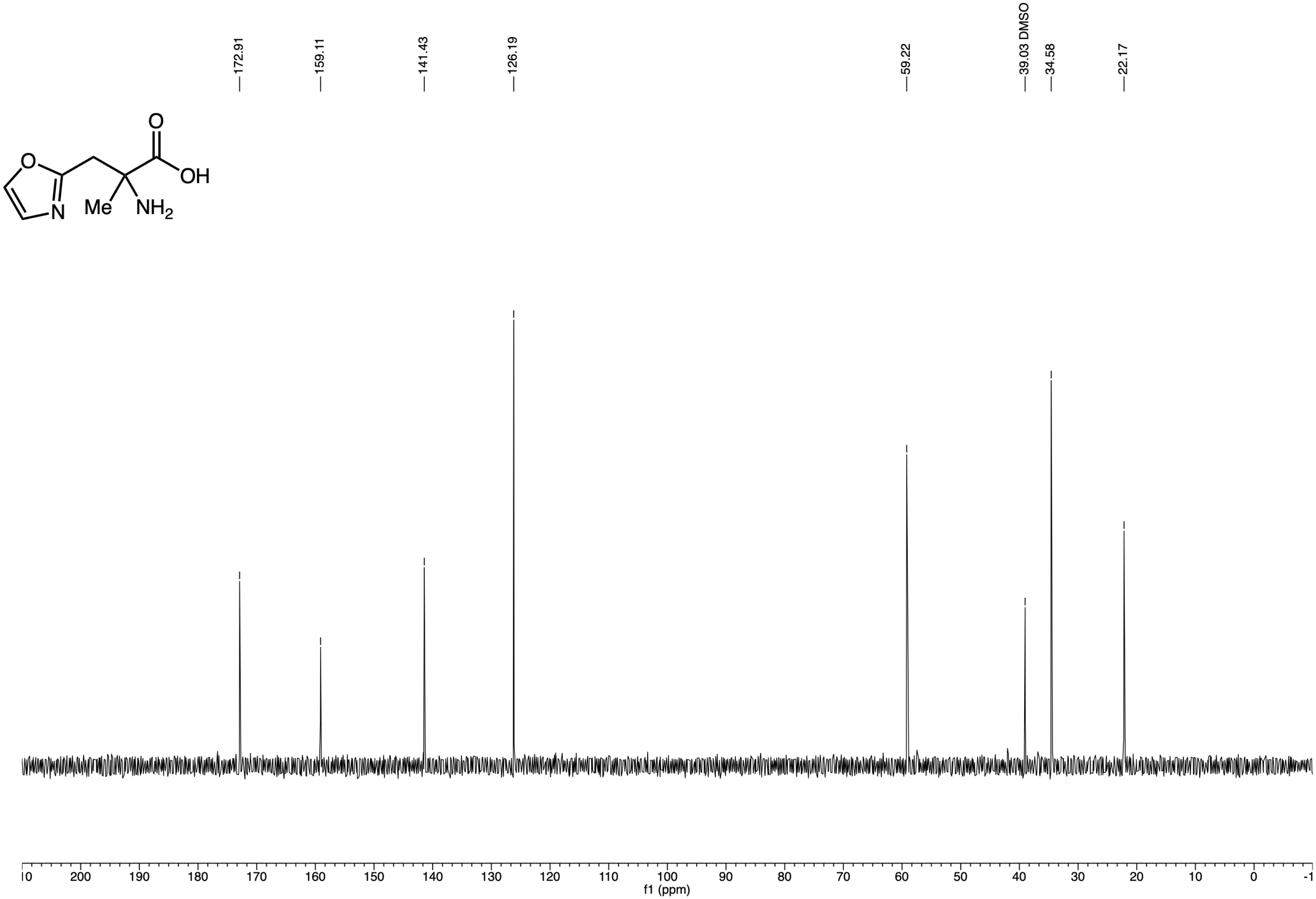

$^1H$ NMR (500 MHz, $D_2O$+HCl) spectrum of 2-amino-2-methyl-3-(5-methylisoxazol-3-yl)propanoic acid (**3t**)

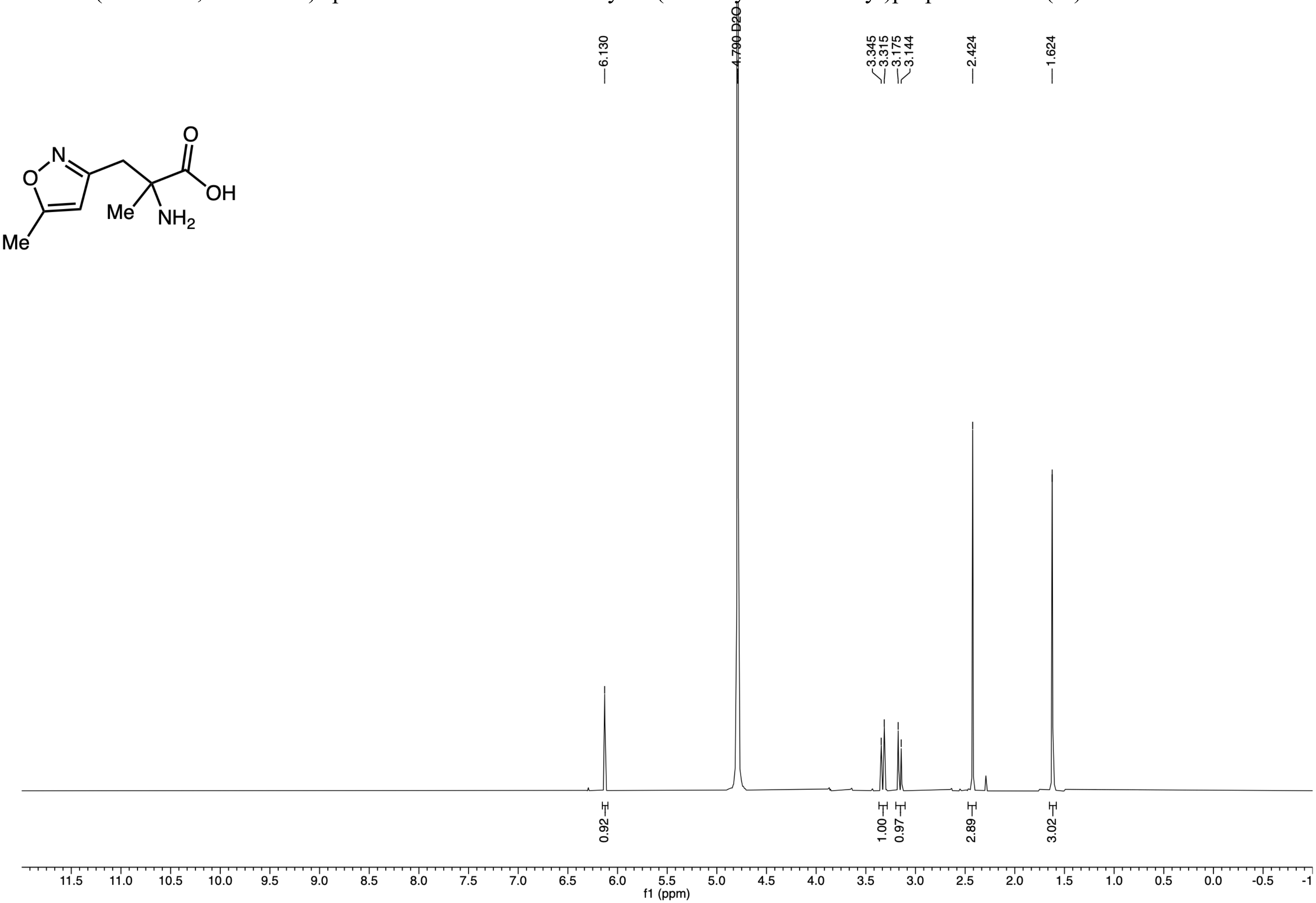

$^{13}C$ NMR (126 MHz, $D_2O$+HCl) spectrum of 2-amino-2-methyl-3-(5-methylisoxazol-3-yl)propanoic acid (**3t**)

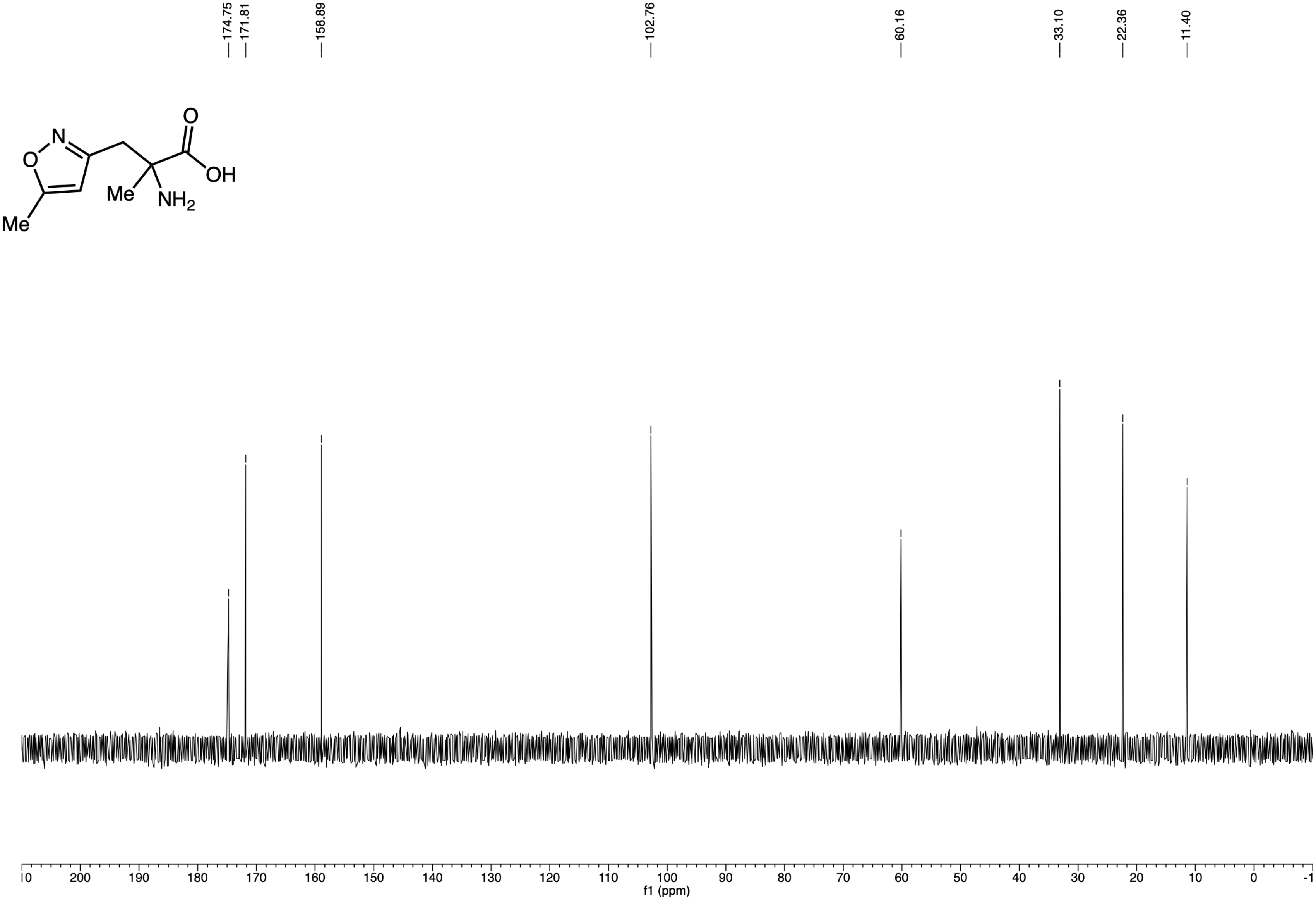

$^1H$ NMR (500 MHz, $D_2O$+HCl) spectrum of 2-amino-2-methyl-3-(1-methyl-1*H*-pyrazol-5-yl)propanoic acid (**3u**)

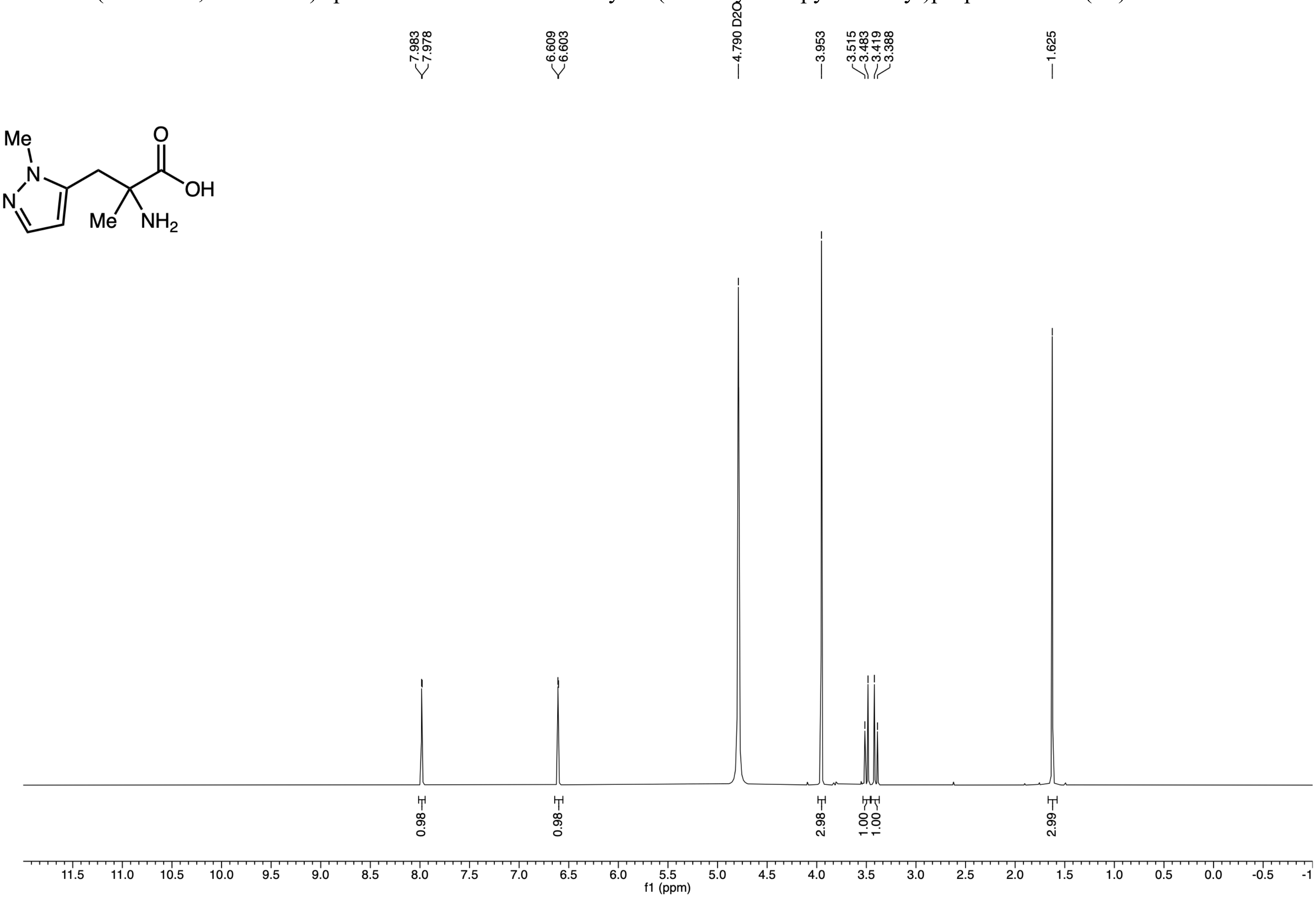

$^{13}C$ NMR (126 MHz, $D_2O$+HCl) spectrum of 2-amino-2-methyl-3-(1-methyl-1*H*-pyrazol-5-yl)propanoic acid (**3u**)

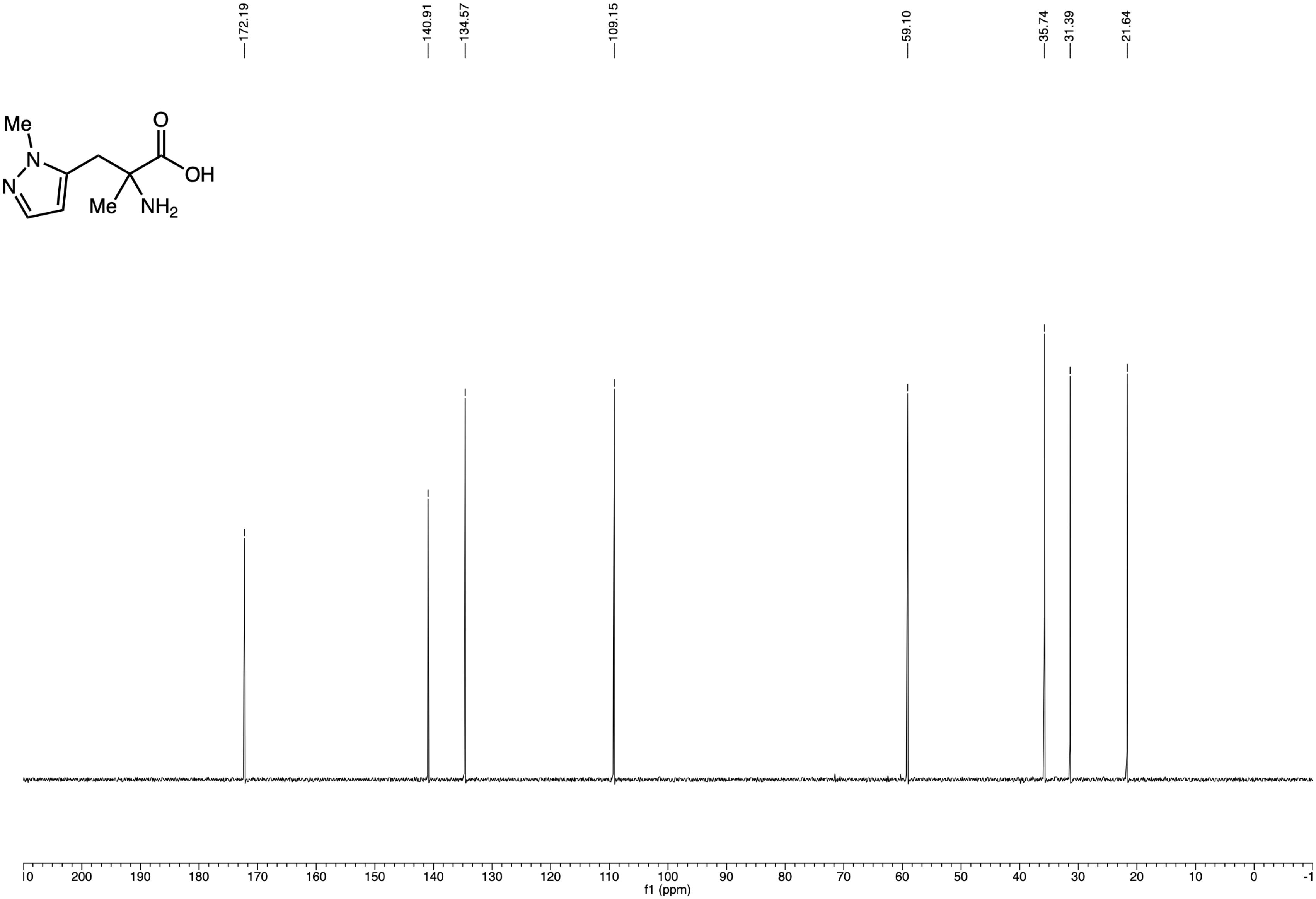
